# ISpickR: A Shiny-based tool for characterizing and selecting Isotopically Labelled Internal Standards for mass-spectrometry-driven metabolomic quantification

**DOI:** 10.64898/2026.12.01.770495

**Authors:** Amandine Rocher, Etienne Rifa, Loïc Le Gregam, Cécilia Bergès, Nina Lager-Lachaud, Lindsay Peyriga, Floriant Bellvert

## Abstract

**Background:** Metabolomics involves the qualitative and quantitative analysis of small molecules (i.e metabolites) within cells or organisms. The use of internal standards (ISTD) is essential for validating analytical methods, ensuring accurate quantification and data standardization. Among the various types of ISTD that can be used, isotopically labelled internal standards (ILIS) enable accurate correction and more reliable quantification. However, ILIS produced from chemistry (che-ILIS) are very expensive, and not all metabolites have labelled analogues available for purchase. The use of biological ILIS (bio-ILIS) produced most of time from microorganism cultivation grown on fully labelled ^13^C substrates enables broad metabolome coverage with significantly lower costs compared with commercially available che-ILIS. However, it is not possible to produce bio-ILIS for every biological matrix, and it is common practice to use bio-ILIS derived from different biological sources. Nevertheless, this process is not straightforward, as metabolic profiles can vary considerably depending on the biological matrix under investigation, making it difficult to select the optimal bio-ILIS to ensure the best coverage and quantification of metabolites. Existing metabolomics software does not provide dedicated computational workflows for the characterization, longitudinal monitoring, and comparative evaluation of globally bio-ILIS mixtures from mass spectrometry data.

**Results:** We present ISpickR, an interactive web application designed to facilitate the use of bio-ILIS in metabolomics. ISpickR features two core modules, IsoDisco and ISselector. The first generates reports that allow users to characterize bio-ILIS and track their evolution over time. It also allows users to characterize cell matrix with a view to conducting isotope labelling samples. The second assists users in selecting the most suitable bio-ILIS for absolute quantification, as well as the optimal bio-ILIS concentration to use for their specific matrix throughout the analytical process. Source code is available at the institutional repository (https://forge.inrae.fr/metatoul/ispickr). The application can be installed locally on all operating systems.

**Conclusion:** ISpickR enables users to characterize, compare and select bio-ILIS for accurate quantification and broad metabolome coverage in metabolomics studies. Its user-friendly and intuitive interface enables users to rationally choose the most suitable bio-ILIS for their experiments as well as monitor its stability over time.

## 1 Background

Metabolomics, a field of systems biology, focuses on the comprehensive analysis of small molecules (i.e metabolites) in biological samples. Widely used in biotechnology, environmental science, food science, and health, it plays a key role in biomarker and drug discovery ([1], [2], [3], [4]).

Metabolomics relies on precise detection and quantification of metabolites. However, achieving absolute quantification with broad metabolome coverage, essential for precise interpretation of metabolomic data, remains a major challenge [5]. Mass spectrometry (MS) is a key analytical tool, valued for its sensitivity, specificity, and capacity to cover a wide range of metabolites [6]. With MS, absolute quantification typically involves the use of external calibration curves, wherein a metabolite of interest is measured across a range of known concentrations between lower (LLOQ) and upper (ULOQ) limits of quantification (Figure 1). These data are then used to calculate sample concentrations through regression analysis. However, variability introduced during sample preparation ([7], [8]) and analytical processes [9] can affect the detected metabolite signals. To address these experimental biases, using an internal standard (IS) from the start of the biological experiment helps standardize the data obtained. Among the various types of standard available, Isotopically Labelled Internal Standards (ILIS) which are enriched with stable isotopes (like ^13^C, ^15^N, ^2^H), offer several advantages as they have the same physico-chemical properties as endogenous molecules and can be differentiated by mass spectrometry [10]. Among the various types of enrichments that can be used, ^13^C ILIS enable the widest coverage of metabolites and prevent chromatographic retention shifts [11]. With MS, carbon isotopologues (i.e., molecular entities that differ only in their carbon isotopic composition) of the same molecule can be distinguished (Figure 1). This makes it possible to differentiate unlabelled molecules (isotopologue M0) originating from the biological sample (^12^C sample) from fully labelled molecules (isotopologue Mn) originating from the ^13^C-ILIS.

**Fig. 1.**
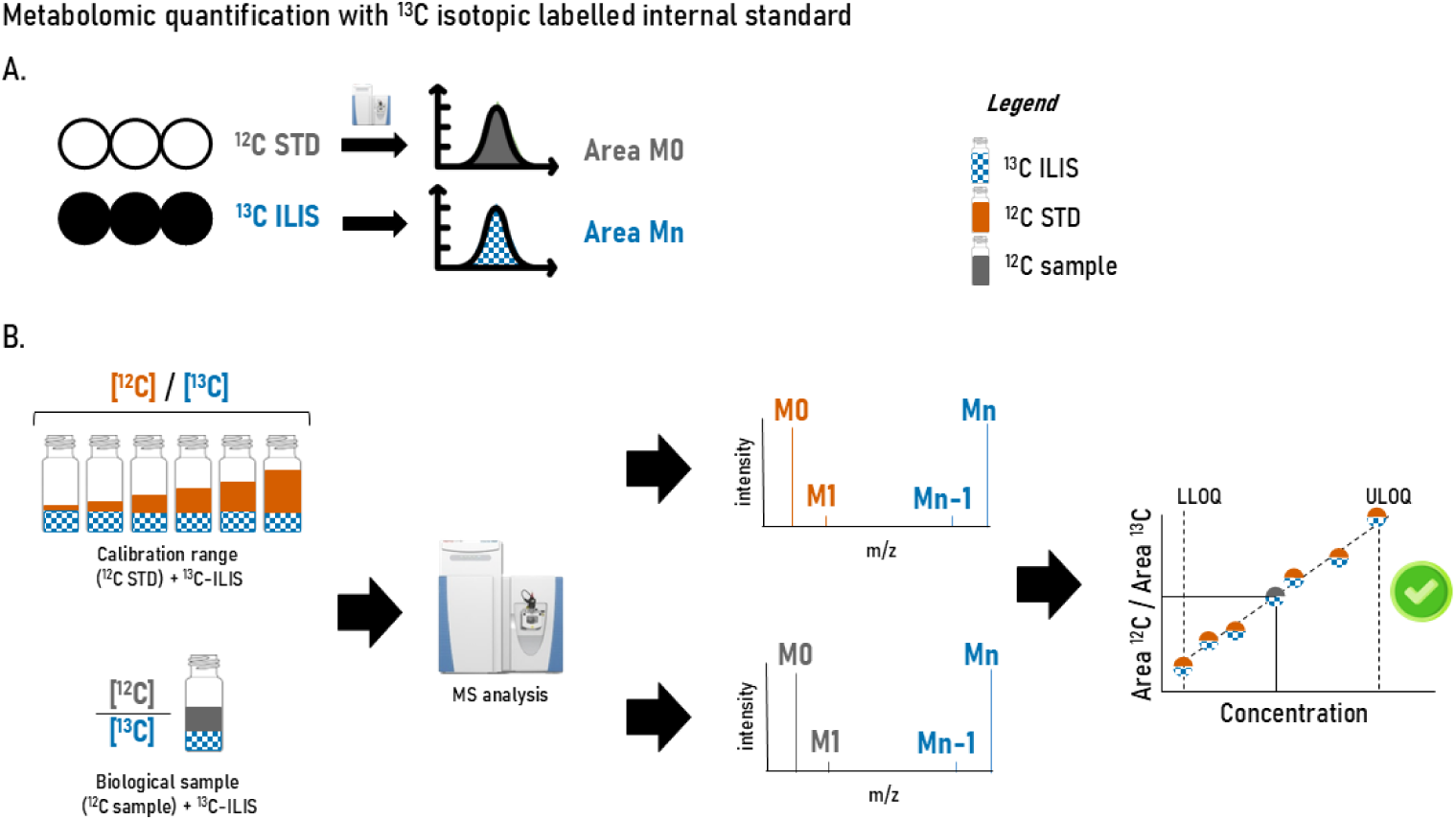
Workflow of Metabolomic Quantification with ^13^C-Isotopically Labelled Internal Standard (^13^C ILIS): A.: Unlabelled standard (^12^C STD, all carbons are ^12^C represented with white circles) and fully labelled standard (^13^C ILIS, all carbons are ^13^C represented with black circles) are analyzed by Mass Spectrometry (MS). Areas are obtained respectively for unlabelled standard (Area M0 because of any ^13^C in the standard) and for fully labelled standard (Area Mn because all carbons are labelled with ^13^C where n is the number of carbons in the molecule). B.: a calibration curve is established by diluting known quantities of ^12^C standards (vermilion) with a constant amount of ^13^C ILIS (blue checkerboard). Biological samples (anthracite grey) are then mixed with ^13^C ILIS in the same proportion as the calibration curve. MS detects signals from all isotopologues (M0 unlabelled, Mn fully labelled). By comparing the ^12^C/^13^C ratio in the sample mixed with ^13^C ILIS to the calibration curve, users can determine the absolute concentration of each metabolite.

However, the limited availability and high cost of chemically synthesized ILIS (che-ILIS) remain significant barriers to their use in the field of metabolomics. An alternative approach is to produce biological ILIS (bio-ILIS) by growing microorganisms on a fully labelled carbon source thereby yielding a labelled metabolic extract which can be added to biological samples as an internal standard [12]. A variety of labelled extracts derived from microorganisms have been developed [13] and are widely used to ensure the accuracy and reliability of MS measurements [14]. The production process involves substituting the natural ^12^C carbon source present in a sample with a carbon source enriched in the stable isotope ^13^C. During cell growth, ^13^C is progressively incorporated until all metabolites synthesized from this carbon source become fully labelled. After growth, the organism’s intracellular metabolites were extracted using protocols suitable for the target metabolite classes. These labelled extracts play a crucial role in quantitative MS workflows, offering robust tools for method validation, calibration, and batch effect [15].

Although powerful, a key limitation of this technique is the metabolome specificity of organisms used to produce bio-ILIS. The production of ^13^C-enriched extracts requires providing the organism of interest with all the carbon sources necessary for its growth in their ^13^C enriched forms which can be difficult and very expensive to achieve for cell types that require a variety of carbon sources for their growth, such as mammalian cells. Microorganisms are therefore primarily used because of their ability to grow on minimal media and, more specifically, on glucose, for which the cost of the ^13^C enriched molecule is affordable. The produced metabolite profiles vary qualitatively and quantitatively depending on the organism and the experimental conditions used to generate the labelled standards, diverging sometimes from those of the studied organism. Consequently, for each new matrix analyzed, experimenters must first identify which pre-existing bio-ILIS provides the closest match to the analyzed samples. Currently, this process relies on an empirical selection of bio-ILIS based on the project’s requirements and the organism under study. Furthermore, the differences between the metabolite’s concentrations of a bio-ILIS and a sample profile make it challenging to determine appropriate calibration concentrations, as predicting which calibration range will include the measured analyte is not straightforward [16].

To address these challenges, we introduce ISpickR, an R-package and an interactive Shiny application ([17], [18]), capable to characterize different ILIS and assists users in selecting the most appropriate for effectively matching the matrices encountered in their projects. The application includes a first module IsoDisco (for Isotopologues Discoverer) allowing users to quantify the various isotopes of a given metabolite in a sample analyzed by mass spectrometry. This module can therefore be used to characterize a biological or chemical ILIS mix as well as a biological matrix prior to isotope profiling experiment. Stability of bio-ILIS over time can also be monitored, ensuring quality control over extended periods. The second module ISselector (for Internal Standard selector) allows to compare different bio-ILIS metabolic profiles and suggest the optimal dilution of samples for maximizing the number of metabolites that are in the calibration ranges, helping users to select the most suitable standard, providing the widest metabolome coverage. To the best of our knowledge, ISpickR is the only software built to characterize and assist users in their use of ILIS. From an eco-friendly perspective, using ISPickR to optimize bio-ILIS usage means consuming fewer samples and performing fewer analyses.

## 2 Implementation

ISpickR is an R package shipped with a graphical user interface built as a Shiny application. It is easy to install on any operating system (see the installation procedure on the GitLab repository). It is composed of two main modules (Figure 2):

- **IsoDisco:** a reporting tool used for matrix characterization and monitoring labelling stability of ILIS over time
- **ISselector:** a decision-making tool to help users choose the (bio-)ILIS that is the most suited for their studied matrix (bacteria, yeast, mammalian, etc).

**Fig. 2.**
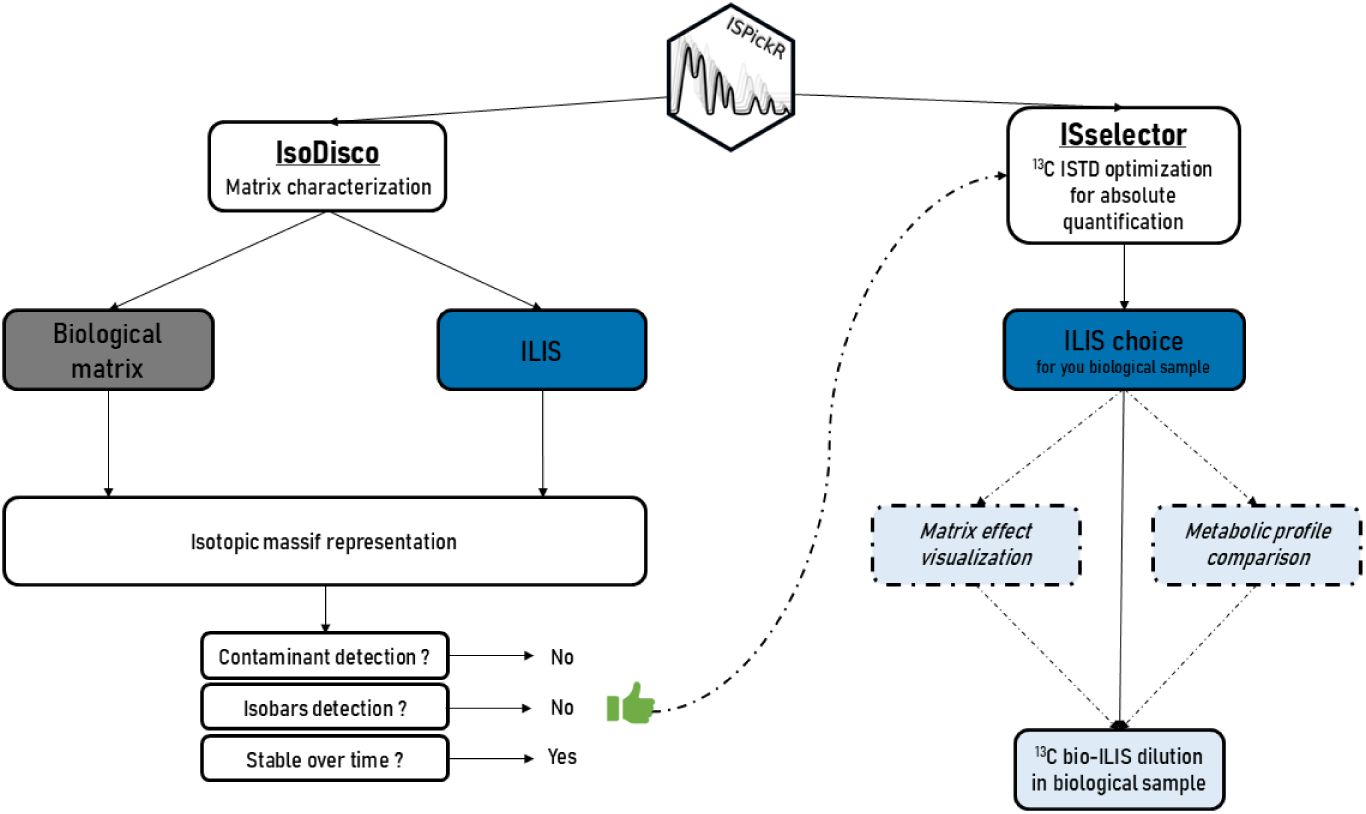
Presentation of the two main modules of ISPickR: i. IsoDisco: this module helps users characterize their ^12^C biological matrices or ILIS ; ii. ISselector: This module serves as a decision-making tool, providing users with key information to help them select the most suitable ILIS for their experiments.

### 2.1 IsoDisco : Time-course matrix characterization

The IsoDisco module (Figure 3) is suited to handle all sort of stable isotopes (such as ^13^C, ^15^N, ^2^H) but to illustrate its operation, the remainder of this article focuses on ^13^C labeling. IsoDisco first calculates the carbon isotopologues distribution (CID) [15] and the average enrichment of all the identified metabolites in our samples [19]. This enables a detailed assessment of metabolite labelling patterns and their temporal stability. This includes verifying the completeness of labelling, detecting signal overlaps between different molecules, and identifying potential anomalies due to contamination or molecular degradation. Such characterization is essential for designing ^13^C-labelled experiments or validating the compatibility of a bio-ILIS with a new sample matrix.

**Fig. 3.**
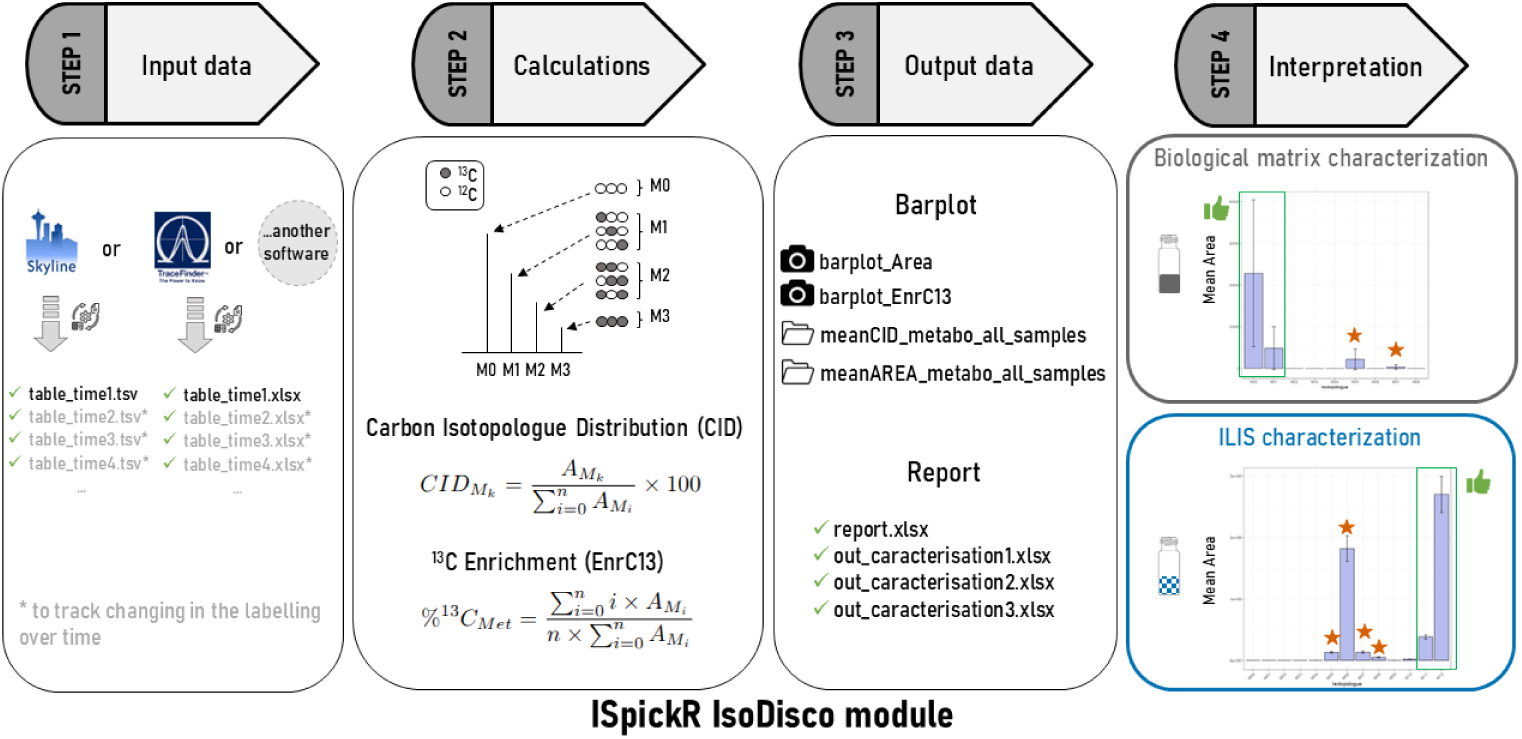
ISpickR IsoDisco process: This module takes as input Skyline, TraceFinder™ output data or manually defined tab-delimited files that include mandatory information with or without time course measurements (Step 1). It calculates the CID and ^13^C enrichment (Step 2), generating figures and reports based on these calculations (Step 3). Users can easily visualize if there are any contaminations or isobars in their matrices (Step 4). Additionally, IsoDisco can handle multiple time points, allowing users to monitor the evolution of the ILIS over time. **Equations details:** *CID_Mk_* : Relative abundance of the *M_k_* isotopologue within the total carbon isotopologue distribution of the metabolite. *A_Mk_* : Peak area corresponding to the *M_k_* isotopologue. *A_Mi_* : Peak area corresponding to each isotopologue *M_i_*. % ^13^*C_Met_*: Percentage of ^13^C enrichment in the metabolite *Met*. *k*: Index of the isotopologue of interest. *i*: Number of ^13^C atoms incorporated into the metabolite, ranging from 0 to *n*. *n*: Maximum number of carbon atoms in the metabolite.

#### 2.1.1 Inputs and outputs

For this module, 2 types of samples can be evaluated depending on what is characterize: an ILIS sample or a biological sample. Every sample can be provided in one or several replicates. The IsoDisco module was designed to accept as input both annotated isotopic profiling data generated from TraceFinder™Thermo Scientific and the output files from the open-source Skyline software [20] in tabulated formats (see Supplementary table S1 and S2). Additionally, a hand-made dataset can be provided as the table structure is consistent with the required format. Users can also (but not mandatory) load a metadata table containing metabolite class to separate results in function of the parameter defined in the table (Supp. Table S3). Once these inputs are provided, the analysis process can be initiated with a single action. The application then performs all necessary computations, generating an Excel report file (in .xlsx format) and producing multiple bar plots as visual representations of the results. To facilitate data management, the application includes a feature that allows users to download all generated files in a single and conveniently packaged archive.

#### 2.1.2 ILIS / sample characterization

For each metabolite, ^13^C enrichment is calculated as well as CID [15]. If several replicates have been analyzed, the software will calculate the mean and standard deviations for each of the data.

IsoDisco provides an archive (zip file) containing: i) barplots representing CID and ^13^C enrichment for each metabolite with error bars if multiple injections were carried out, and ii) a detailed report in xlsx format with all calculated metrics (detailed CID values, ^13^C enrichment) and color coding to effectively detect potential anomalies in the labelled standard or in a biological sample. As illustrated in Figure 3 step 4, it may be useful for detecting the presence of certain metabolites isotopologues that we would not expect to find in our sample thereby enabling to identify contaminations corresponding to signal with the same m/z (isobars). For easier interpretation, the metabolites can be grouped into specific categories such as metabolic classes or metabolic pathways.

For stability monitoring, several input files can be individually added to IsoDisco to compare ^13^C labelling of the different metabolites at different time points. Users can load multiple files (e.g., multiple timepoints), allowing the module to generate dodged bar plots that visualize all timepoints in a single figure, facilitating the assessment of quantification stability over time. The bars are color-coded to indicate distinct timepoints (see an example in supplementary Figure S1).

### 2.2 ISselector: bio-ILIS optimization for absolute quantification

ISselector is used to compare multiple bio-ILIS and determine which one provides the highest coverage of quantifiable metabolites in the biological samples under study. In this section, we will detail how ISselector addresses each of these key points:

- The maximum number of metabolites that are within calibration ranges
- The effect of adding a bio-ILIS into the studied sample must be as low as possible
- Metabolic profiles (i.e. ratios between metabolite pools) must be as close as possible

#### 2.2.1 Input data

For ISselector module, different sample preparation conditions must be produced. A biological sample mixed with water and different bio-ILIS (ie bio-ILIS 1 and bio-ILIS 2). In addition, two calibration ranges were prepared by diluting the calibration standards with either bio-ILIS 1 or bio-ILIS 2. All prepared samples and calibration ranges were subsequently analyzed by MS.

ISselector requires the following datasets to run (in tabulated formats such as tsv, csv, xlsx, an example is illustrated in Figure 4, step 1):

A. The features table (Supp. table S4) containing for each sample the ^12^C and ^13^C metabolite signal areas. An example dataset is shipped with the tool as a template.
B. A metadata table (Supp. table S5) including relevant information for each analyzed sample, indicating whether the samples are injected with or without bio-ILIS and which bio-ILIS is added to the biological samples.
C. A table containing the lower (LLOQ) and upper (ULOQ) limits of quantification (given as ^12^C/^13^C ratio) of each metabolite for each calibration range and with each bio-ILIS adding (Supp. table S6). This table will be used to determine the theoretical dilution factor that maximizes the number of metabolites quantified within their respective calibration ranges.

**Fig. 4.**
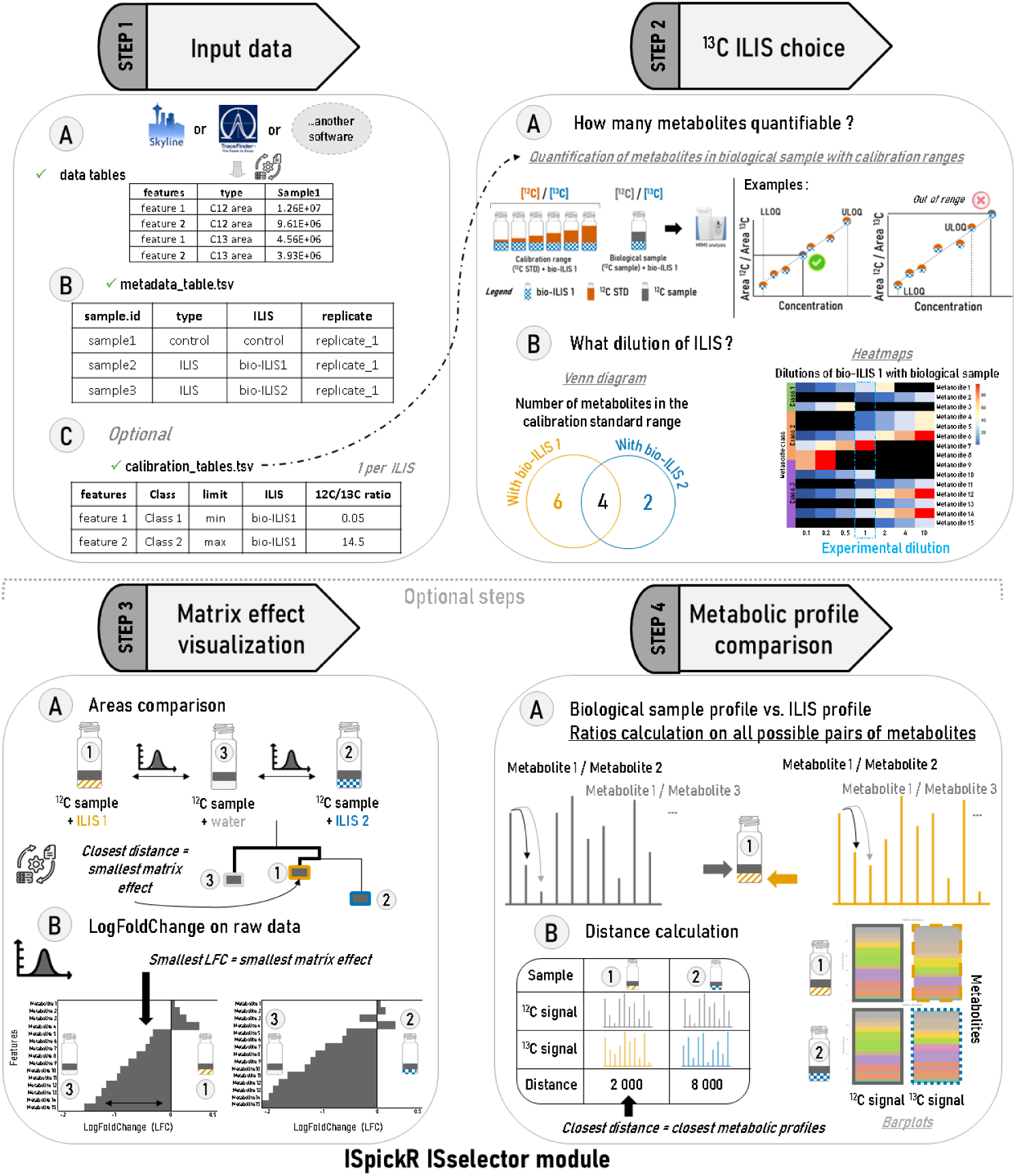
Main features of ISselector: 1. Users need to provide a table containing measured signals, metadata table, and an optional calibration table. 2. ISselector enables users to compare the ^12^C/^13^C ratio across specific bio-ILIS dilutions to achieve the highest metabolome coverage. **Optional steps:** Matrix effect and metabolic profiles analysis: 3. Hierarchical clustering and bar plots of metabolite signals (log-fold change) are provided to assess the effect of bio-ILIS on the metabolite signals. 4. Bar plots of distances and stacked bar plots of ^12^C and ^13^C profiles are provided, allowing users to compare the metabolic profile of ^12^C signals versus ^13^C signals from the same samples with bio-ILIS.

#### 2.2.2 ILIS choice based on metabolome coverage and optimal dilution determination

Once the three tables are uploaded to the application, the user validates the dataset and proceeds to the next submodule. The user can select samples with bio-ILIS to compare with control samples (without bio-ILIS) and ensure that both labelled and unlabelled signals are properly accounted for. The user can apply a Log10 transformation followed by auto-scaling to homogenize inter-sample distributions [21] and then proceed with the analysis.

The first submodule is an interface that calculates the ^12^C/^13^C ratio, coupled with a theoretical dilution factor applied to the bio-ILIS. If ^12^C/^13^C ratios are already present in the uploaded dataset, the module will prioritize using these values. This is particularly relevant when using results from extraction software, which can calculate the ratios for metabolites that are missing by referring to structurally or chemically similar compounds in the bio-ILIS, even if it be preconized to use the same molecule than for ^12^C biological molecule as ILIS. If ^12^C/^13^C ratios are missing in the table uploaded previously, ISPickR will calculate and use them in this submodule by extracting ^12^C areas and ^13^C areas and calculating ^12^C/^13^C ratios.

ISselector enables the user to calculate the bio-ILIS dilution that includes the most metabolites within the calibration range. To calculate optimal dilution, the theoretical ratio of each metabolite for selected samples containing the standard is calculated as described in equation 1.

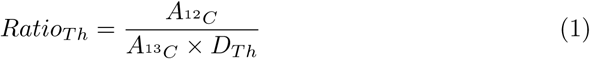

*where Ratio_Th_ is the theoretical ratio, A_^12^C_ and A_^13^C_ are the respective peak areas, and D_Th_ is the theoretical dilution/concentration factor applied to the labelled standard (nine factors ranging from 0.1 to 10)*.

After comparing with the input calibration range, the module identifies which metabolites fall within the range. A Venn diagram and heatmap are generated to help the user identify which standard at which concentration allows for the maximum number of metabolites to be within the range (Figure 4, step 2). The user can display a Venn diagram by selecting the dilution factors applied to the quantification obtained in samples with the bio-ILIS1 or the bio-ILIS2.

#### 2.2.3 Matrix effect visualization

In metabolomics experiments, it is recommended to assess the effect of adding a bio-ILIS to the sample, as it may influence signal intensities and overall data quality (i.e signal loss due to matrix effects). This part of the analysis compares the ^12^C signal in samples with and without bio-ILIS by calculating the Euclidean distance between their respective profiles, followed by hierarchical clustering [22]. This enables users to identify the bio-ILIS that has the least impact (i.e the smallest distance) on the ^12^C signals of the biological sample. Finally, users can generate a log fold-change bar plot between two specific samples (e.g., with and without a bio-ILIS) to highlight the features whose signals are most impacted by the addition of the labelled standard. This comparison can be made on several bio-ILIS to determine the one that has the least effect on the signals in our samples (Figure 4, step 3).

#### 2.2.4 Metabolic profile comparison

Depending on the organism or environment, metabolite concentrations may vary in a class-specific manner. When choosing a bio-ILIS, it is important that the metabolic profile be as similar as possible to the studied biological sample.

In this part of the analysis, only biological samples mixed with bio-ILIS are used. ^12^C area (from biological sample) profiles will be compared to ^13^C area profiles (from bio-ILIS). An initial calculation is performed to calculate the inter-metabolite ratio for each sample based on the labelled and unlabelled signals (equation 2). As in the first step, Euclidean distances are generated using the inter-metabolite ratios to guide the user to the bio-ILIS that has the closest metabolic profile to the biological sample (Figure 4 step 4).

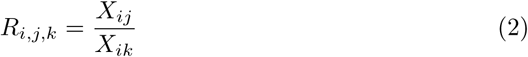

*where X is the area table, i the sample, j the first metabolite, k the second metabolite*.

## 3 Results / Use case

To demonstrate the potential of ISpickR, we used a use case where the aim of the study was to quantify the metabolites present in a new matrix derived from mammalian cells. Since mammalian bio-ILIS is not available, we decided to evaluate available bio-ILIS from two other organisms: ^13^C-yeast-ILIS and ^13^C-bacteria-ILIS.

In the use case, we used ISPickR to:

- Characterize the two bio-ILIS using the IsoDisco module.
- Identify which bio-ILIS allows the best quantification for metabolites in mammalian cells with ISselector.
- Evaluate if no isobaric compounds correspond to the isotopologues of the target metabolites analyzed in mammalian cells using the IsoDisco module, in preparation for upcoming isotopic labeling experiments.

For this use case, 5 samples were produced for IsoDisco part:

- ^13^C-yeast ILIS (1 replicate)
- ^13^C-bacteria ILIS (1 replicate)
- Mammalian cells extracts (3 replicates)

And 21 samples were produced for ISselector part:

- Mammalian cells extracts diluted with water (50/50, v/v) (3 replicates)
- Mammalian cells extracts diluted with ^13^C-yeast ILIS (50/50, v/v) (3 replicates)
- Mammalian cells extracts diluted with ^13^C-bacteria ILIS (50/50, v/v) (3 replicates)
- 6 points calibration range diluted with ^13^C-yeast ILIS (50/50, v/v)
- 6 points calibration range diluted with ^13^C-bacteria ILIS (50/50, v/v)

All datasets are publicly available on Metabolights (accession number: MTBLS15918). The full processing of these datasets is described in the Supplemental Data S1, Materials and Methods section.

### 3.1 IsoDisco

For IsoDisco use case, ^13^C-yeast-ILIS characterization will be discussed, full results are available in Supplementary Data 2. ^13^C-bacteria-ILIS and mammalian cells biological matrix characterization results are available in supplementary data (Supplementary data 3 and 4).

For ^13^C-yeast-ILIS characterization, we first loaded Skyline formatted table from the preprocessed sample. We also provided a metadata table to separate the results according to metabolite classes. In output, IsoDisco provides a report file of the ^13^C-yeast-ILIS analysis (Figure 5) and visualization barplots figures of total area, CID and ^13^C enrichments of all metabolites analyzed (Supplementary Data 2). We can observe that most of the metabolites, like Fructose-6-Phosphate (Fru6P), exhibit nearly fully labelled carbons. It is also possible to highlight metabolites completely unlabelled, such as Adipate, with 100% in M00. This may be due to matrix contamination or an isobar in the biological sample (i.e., it could be a different molecule and not Adipate). Additionally, users can identify isotopologue contamination by isomers in partially labelled molecules, such as Acetoacetate (AcetoAc) or Citrate.

**Fig. 5.**
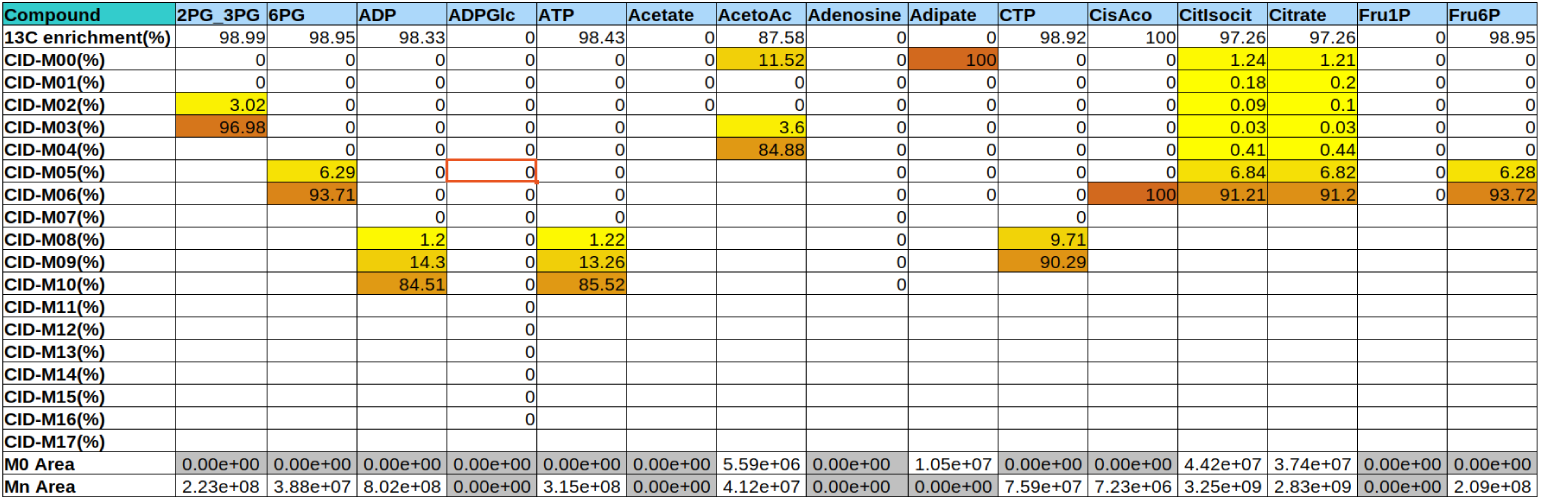
Capture image of the IsoDisco report generated from an analysis of ^13^C-Yeast-ILIS not diluted.

A detailed characterization of our two bio-ILIS samples (^13^C-yeast-ILIS and ^13^C-bacteria-ILIS) was performed using a combination of three complementary analytical methods, in order to evaluate these two extracts to quantify metabolites of the central metabolic pathway (organic acids, nucleotides, and phosphorylated sugars), amino acids, and coenzymes A. All characterizations using these three analytical methods (Central metabolite, amino acids, coenzymes A) were performed with ISpickR (IsoDisco module). All results are available in the Supplementary Data 5.

### 3.2 ISselector

For ISselector use case, the objective is to determine which bio-ILIS is the best for the mammalian extract quantification. To answer this question, we used ISselector module to:

- determine the number of quantifiable metabolites using each of the two bio-ILIS
- determine the impact of bio-ILIS addition on the signals of the metabolites of interest
- compare the profile of our biological extract with the profile of each bio-ILIS

We first loaded the Skyline formatted table from the preprocessed samples (Figure 4 step 1). A metadata table was then used to distinguish the biologicals samples from the two bio-ILIS. Finally, we imported the calibration range table containing the lower (LLOQ) and upper (ULOQ) limits of quantification (given as 12C/^13^C ratio) of each metabolite across all calibration ranges and for each bio-ILIS (^13^C-yeast-ILIS and ^13^C-bacteria-ILIS).

The first sub-module (Figure 4 step 2) aims to determine the best bio-ILIS to obtain the largest metabolome quantification and the most appropriate bio-ILIS dilution. We can see that the sample dilution x1 with yeast-^13^C-ILIS provides 31 quantified metabolites (Figure 6). For more details on this dilution, users can click on the corresponding row to display a Venn diagram that will help to identify which metabolites can be quantified with each bio-ILIS. An additional heatmap allowing users to visualize an overview of metabolome coverage for each dilution for the two compared bio-ILIS is also provided (Figure 7).

**Fig. 6.**
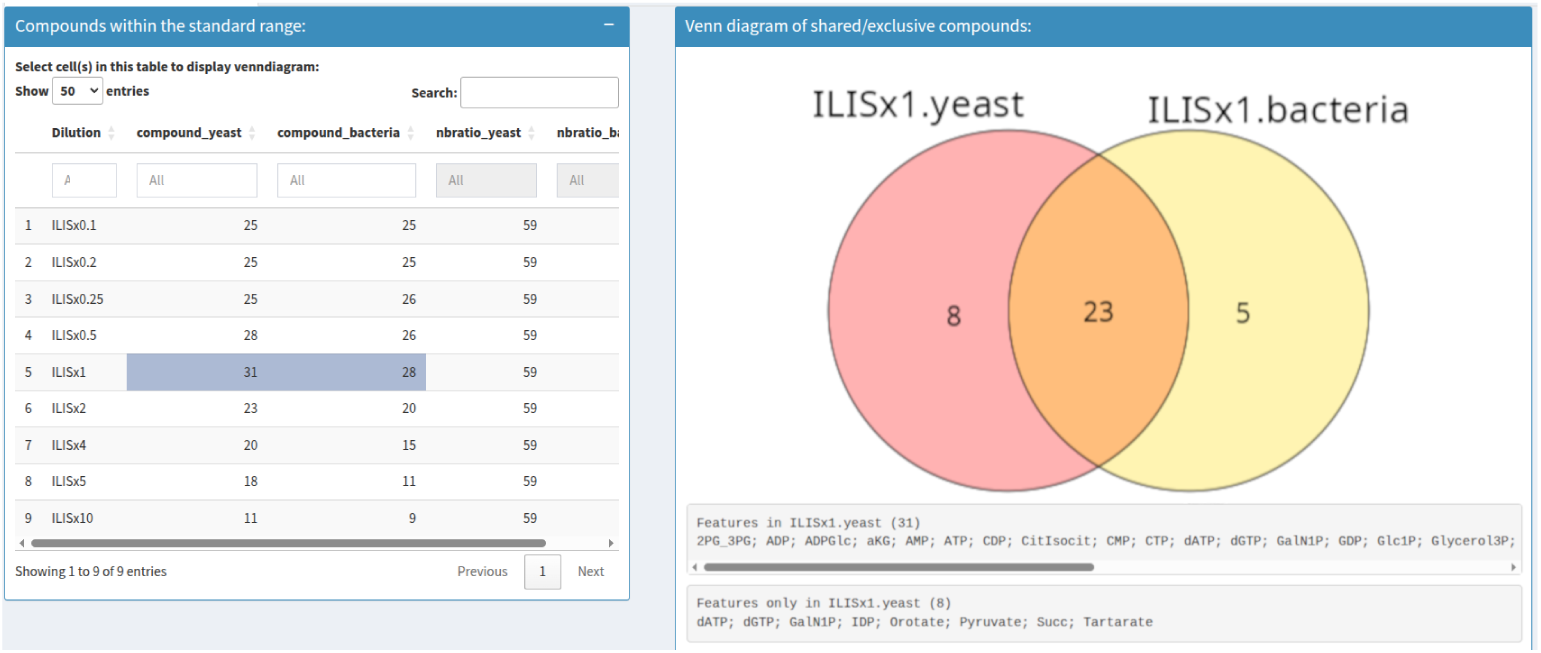
Venn Diagram and interactive tables to display features fitting standard ranges.

**Fig. 7.**
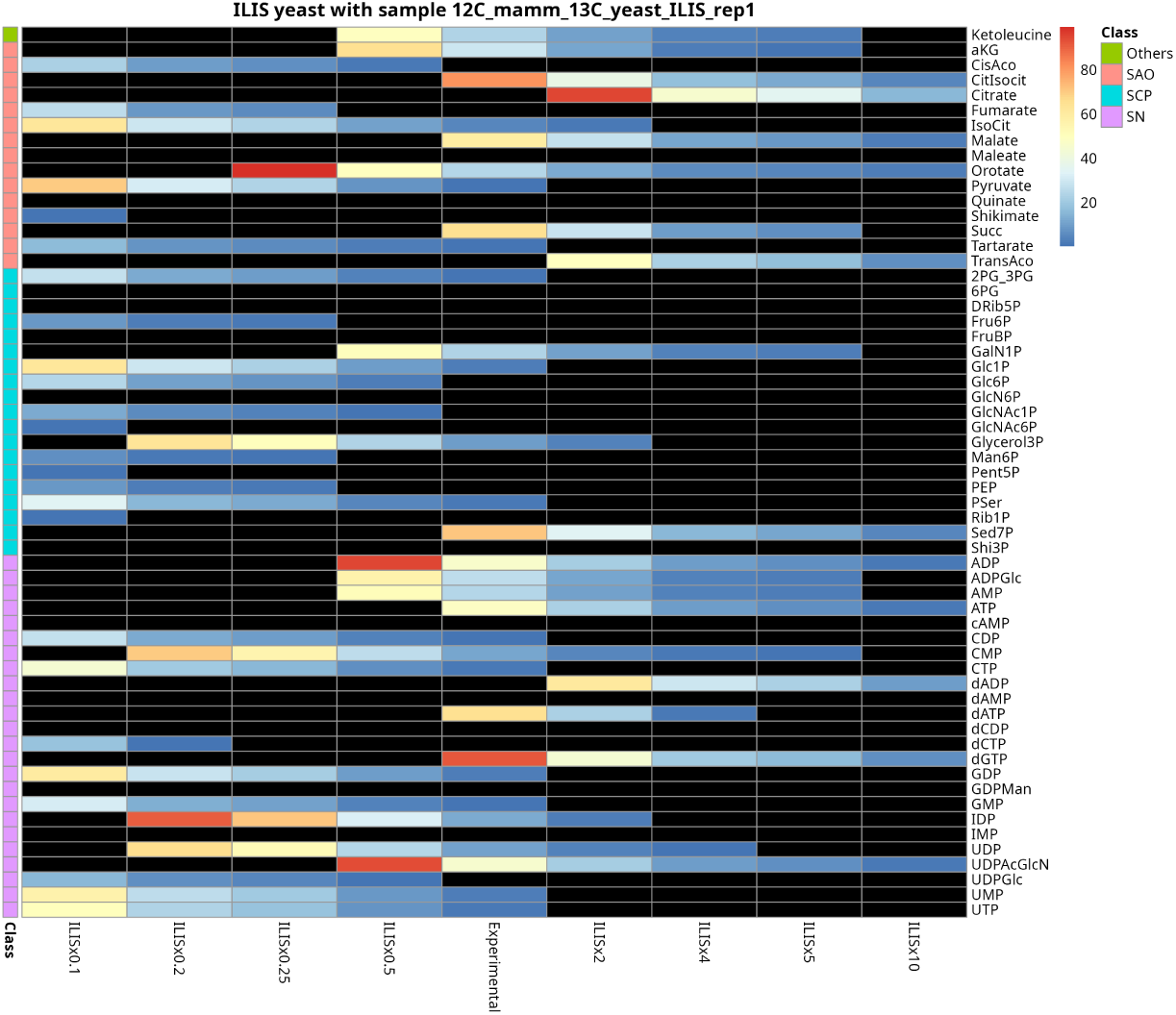
Heatmap showing the position of each metabolite within its range depending on the applied dilution factor for the yeast bio-ILIS (heatmaps are generated for both bio-ILIS in ISPickR). The heatmap shows, for a given dilution factor, the position of each metabolite within its range (dark blue indicates values close to the minimum of the range, while red indicates values close to the maximum). The black cells indicate that, for the dilutions applied, the metabolites are outside its calibration range.

The second sub-module (Figure 4 step 3) aims to determine the matrix effect of the 2 bio-ILIS on 12C-signals of mammalian cells samples. Thanks to the dendrogram and the distance matrix generated (Figure 8), it is first possible to evaluate a base distance between the sample replicates diluted with water (0.933 and 1.421) corresponding to the technical variability. We can then see that the distance between samples with water and sample with ^13^C-bacteria-ILIS (distance = 1.6 +/- 0.065) is lower than the one with ^13^C-yeast-ILIS (distance = 2.434 +/- 0.045) meaning that ^13^C-yeast-ILIS has more impact on 12C-signals of mammalian cells samples than ^13^C-bacteria-ILIS.

**Fig. 8.**
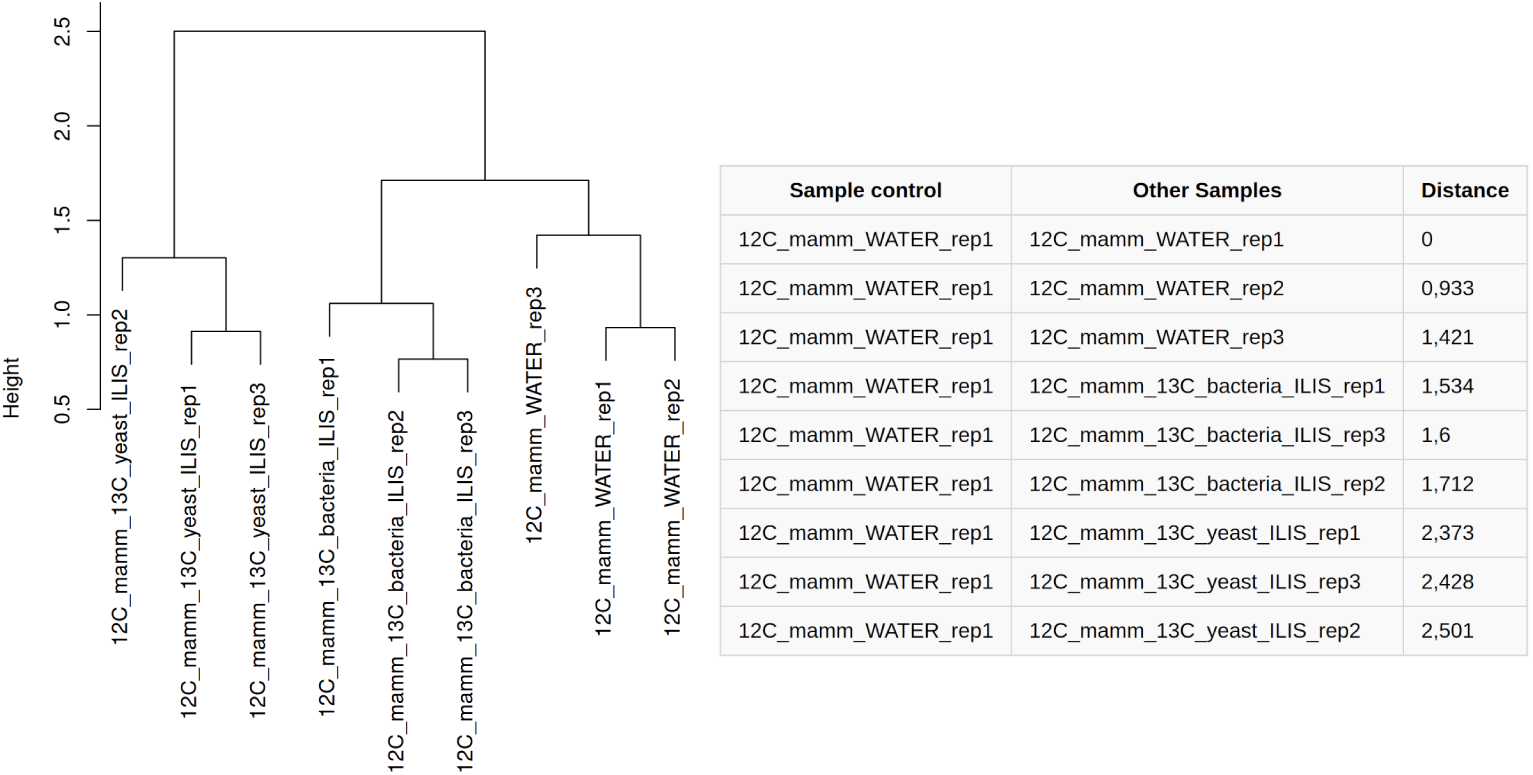
Impact of the ILIS on metabolites quantification (dendrogram and distance matrix).

Additional figures are available, including a bar plot displaying the log fold-change in quantification between two samples (Figure 9). Here, the potential effect of ^13^C-bacteria-ILIS addition on ^12^C metabolite signals was assessed for each metabolite by comparing samples with and without ILIS addition. We can see that for most metabolites, the signal decreases with the addition of ^13^C-bacteria-ILIS with the greatest decrease observed for dCTP (log fold-change of -0.20 (2^-0.20^=0.87)). The signal of some molecules is, however, more intense, as is the case with Shikimate-3-Phosphate (Shi3P) (log fold-change equal to 0.19).

**Fig. 9.**
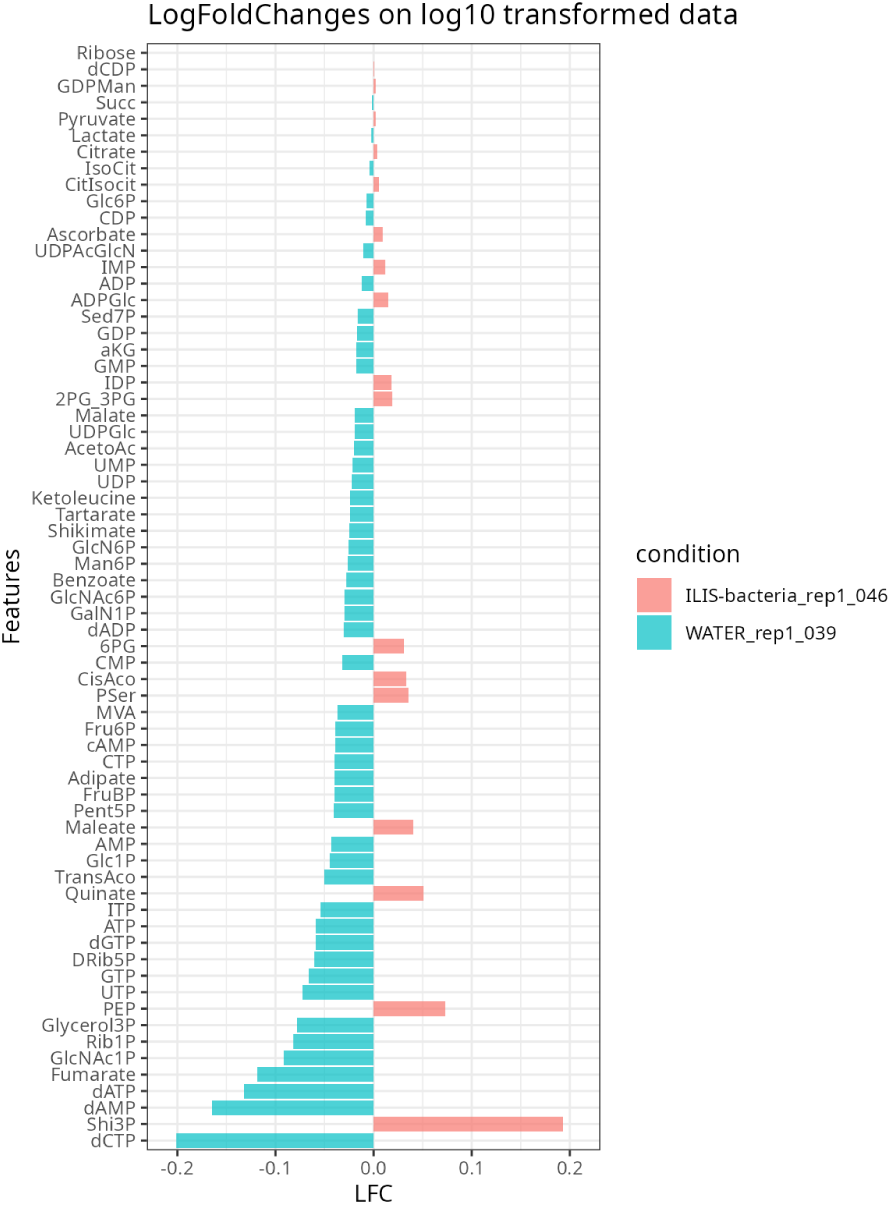
Barplot representing log fold-change of quantification between pairs of samples (mammalian cells diluted with water – replicate 1 versus mammalian cells diluted with ^13^C-bacteria-ILIS –replicate 1).

The fourth step of the analysis (Figure 4 step 4) involves comparing the metabolic profiles directly on the mix sample containing mammalian cells extract with a bio-ILIS in order to compare cell extract metabolites signals (^12^C signals) to the bio-ILIS metabolites signals (^13^C signals).

More precisely, a table of inter-metabolite ratios is calculated, and a distance matrix along with a barplot is generated (Figure 10). A global representation is also provided to have an overview of metabolites proportions in the different samples (Figure 11). In our use case, these results show that the metabolic profile of the ^13^C-yeast-ILIS (mean distance = 39.9) is more similar to the metabolic profile of the mammalian biological sample compared to the sample with ^13^C-bacteria-ILIS (mean distance = 47.2).

**Fig. 10.**
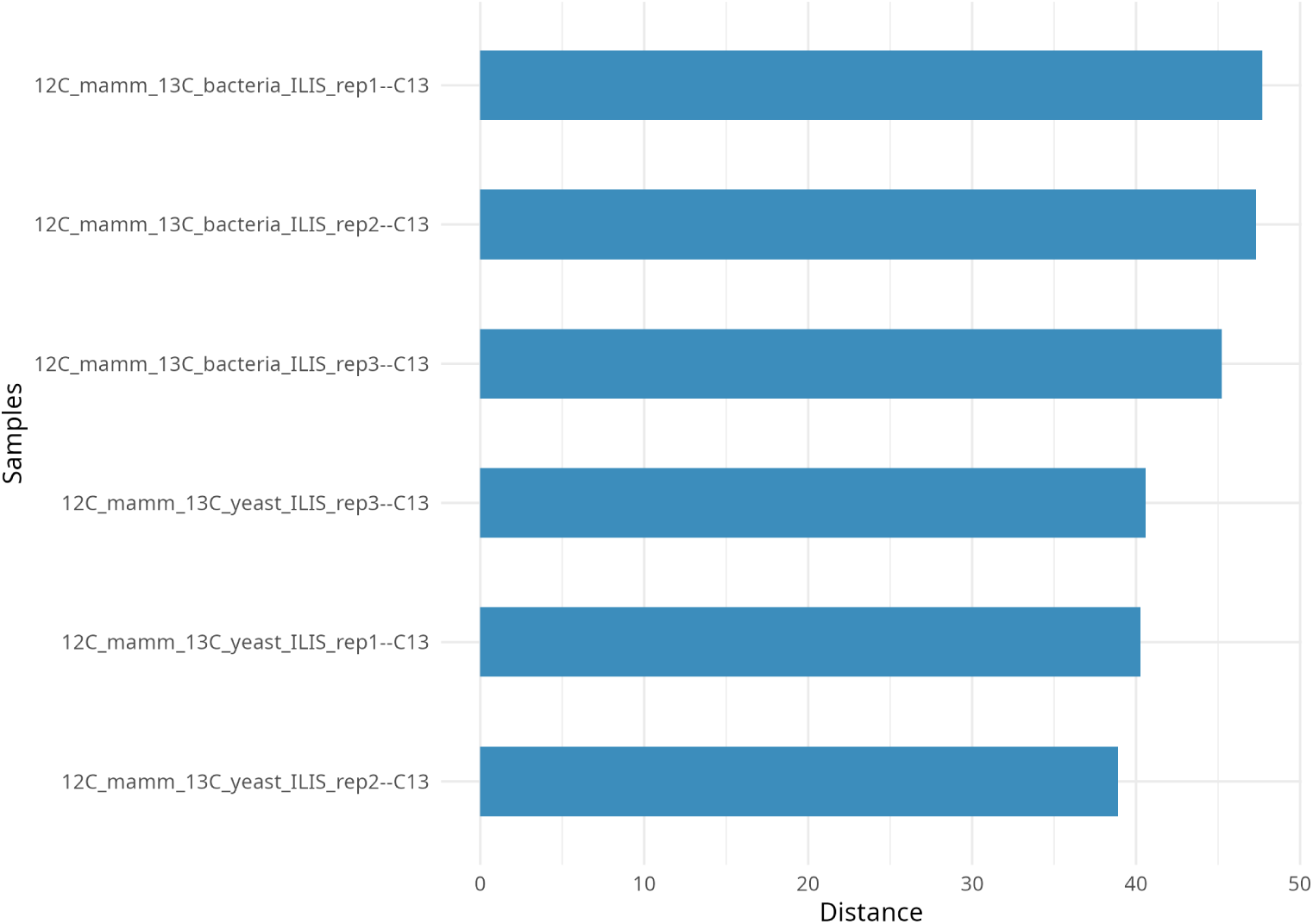
Barplot of calculated distances showing comparison of metabolic profiles of samples with ILIS (labelled versus unlabelled inter-metabolite ratio).

**Fig. 11.**
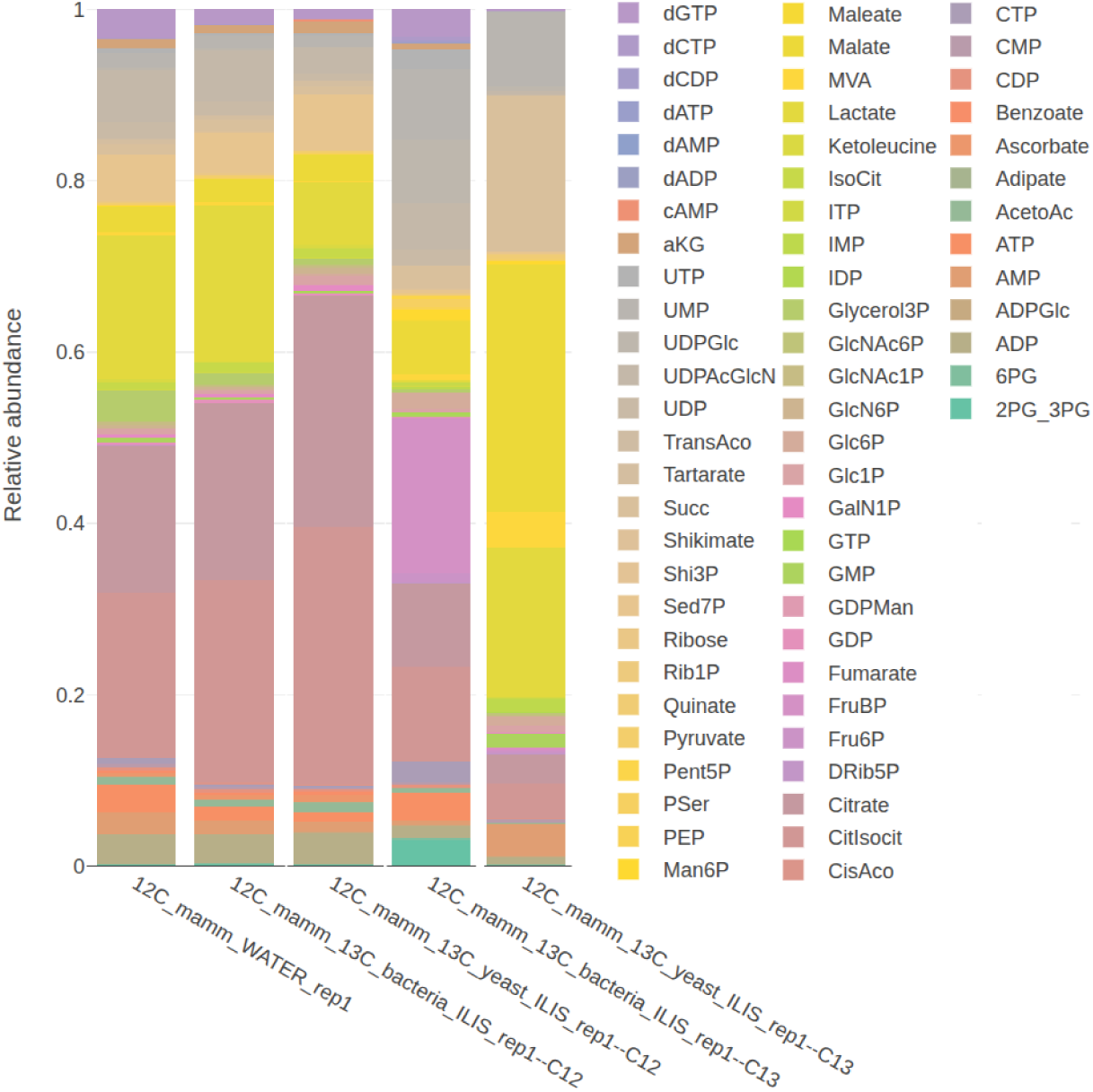
Stacked barplot, representing relative proportion of each ^12^C metabolites areas in the differents samples. (^12^C biological sample, ^12^C biological sample + ILIS, and ^13^C biological sample + ILIS)

After analyzing all the results obtained with ISselector, we decided to select the ^13^C-yeast-ILIS in order to quantify as many metabolites as possible in the mammalian cell samples and to achieve the best possible coverage.

## 4 Conclusion

ISpickR is a user-friendly Shiny application that enables researchers to characterize and select the optimal ILIS for MS analyses without requiring extensive resources. The first module of ISpickR, IsoDisco, provides an intuitive interface for characterizing mixtures of ILIS derived from biological extracts or synthesized chemically and for monitoring the stability of the labelling over time. It can also be employed to assess the characterization of biological matrix samples for labelling experiments. The second module, ISselector, offers a suite of visualization tools and statistical analyses that serve as a decision support system, helping users choose the most appropriate bio-ILIS for a given matrix. This software supports analyses with any stable isotopes (e.g., ^13^C, ^15^N, ^2^H). For reproducibility, the package includes fully documented command line functions that allow users to replicate the same workflows outside the Shiny interface.

In our case study, IsoDisco was used to characterize two bio-ILIS, one obtained from a ^13^C-labelled bacterial extract (^13^C-bacteria-ILIS) and from a ^13^C-labelled yeast extract (^13^C-yeast-ILIS). The metabolite extract from mammalian cells was also analyzed with IsoDisco module in order to facilitate subsequent isotopic labelling experiments. Subsequently, the ISselector module assessed the benefit of adding these two bio-ILIS for quantifying various metabolites in a mammalian extract, allowing us to identify ^13^C-yeast-ILIS as the most suitable bio-ILIS for this new matrix.

## Availability and requirements

- **Project name:** ISPickR (Isotopic Standard PickeR)
- **Project home page:** https://forge.inrae.fr/etienne.rifa/ispickr
- **Operating system(s):** Platform independent
- **Programming language:** R 4.5.1
- **Other requirements:** rtools, git, web browser
- **License:** GNU GPL
- **Any restrictions to use by non-academics:** None

## Abbreviations

13C-ISTD: Carbon ^13^C Internal Standard
a.u.: Arbitrary Unit
bio-ILIS: Biological ILIS
che-ILIS: Chemically produced ILIS
CID: Carbon Isotopologue Distribution
ILIS: Isotopically Labelled Internal Standards
ISTD: Internal Standard
LLOQ: Lower Limit of Quantification
m/z: Mass-to-charge ratio
MS: Mass Spectrometry
NMR: Nuclear Magnetic Resonance
OD: Optical Density
SAO: Organic Acids Standards
SCP: Phosphorylated Compounds Standards
SN: Nucleotides Standards
ULOQ: Upper Limit of Quantification

The metabolites names abbreviations, complete names and corresponding identifiers are reported in the Supplementary data 6.

## Acknowledgements

We would like to thank the SOFerm platform (TBI, Toulouse) for their technical support and Nicolas Cabaton (Toxalim, INRAE, Toulouse) for his helpful collaboration. We would like to thanks MetaboHUB infrastructure funded by the Agence Nationale de la Recherche under the France 2030 program (MetaboHUB ANR-11-INBS-0010 ; MetEx+ ANR-21-ESRE-0035; MetaboHUB (JVCE) ANR-24-INBS-0012).

## Ethics approval and consent to participate

Not applicable

## Consent for publication

Not applicable

## Availability of data and materials

The datasets are also available online at: https://www.ebi.ac.uk/metabolights/editor/study/REQ20260904223517

## Authors’ contributions

AR, ER, LLG, CB, NLL, LP, and FB conceived the idea. ER and LLG developed ISPickR. NLL and AR analyzed data. AR, CB, ER, NLL and LLG wrote the manuscript. All authors read and approved the final manuscript.

## Supplementary Tables and Figures

**Table S1.**
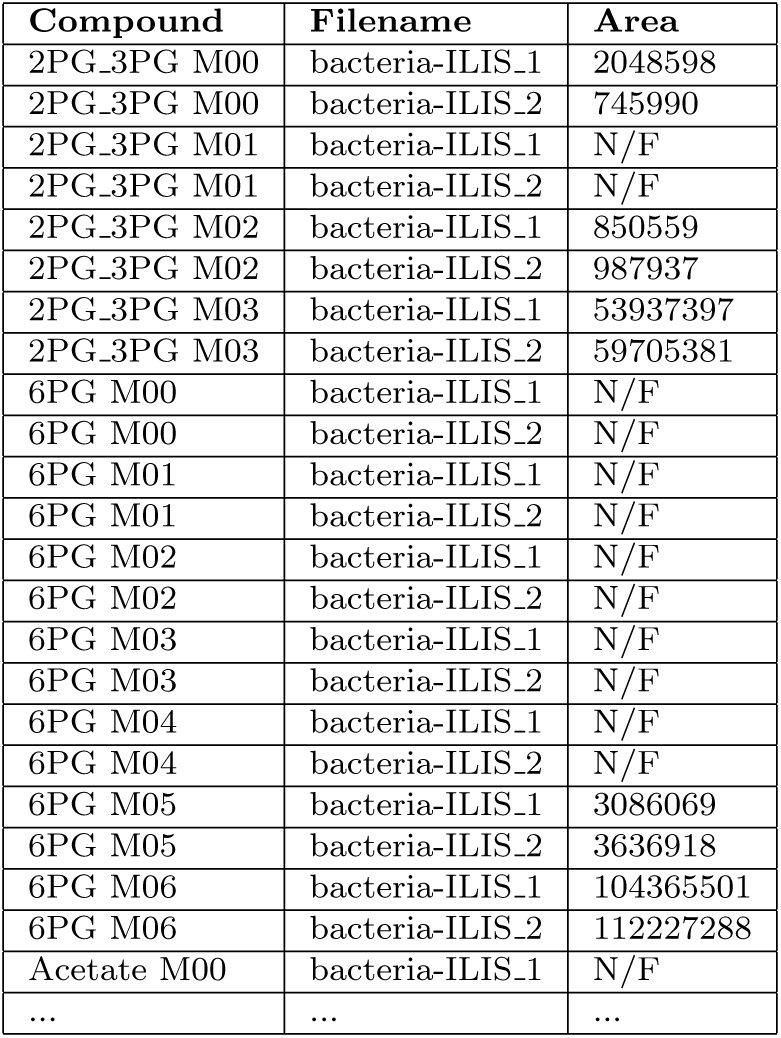
IsoDisco input: TraceFinder table minimal dataset example.

**Table S2.**
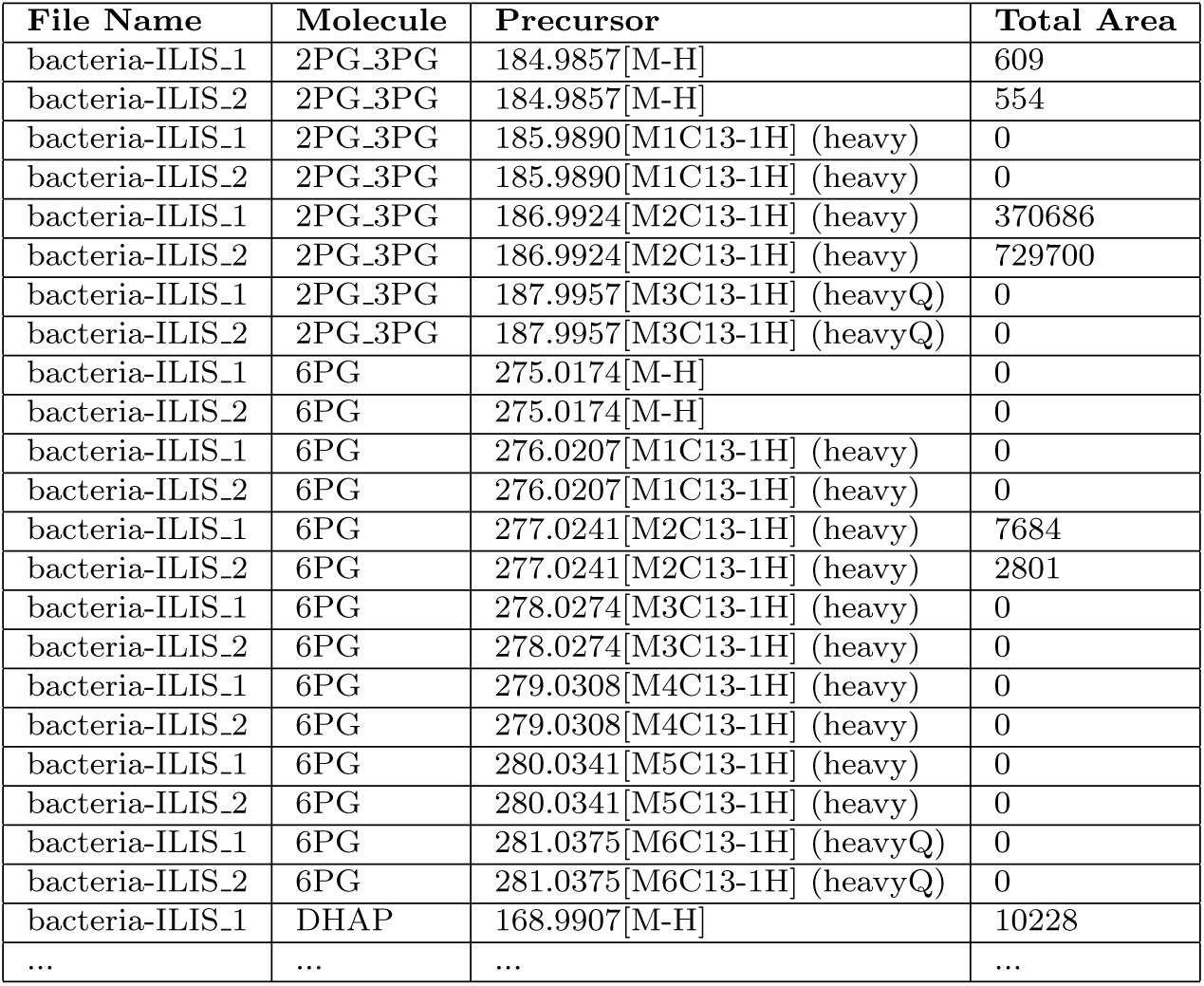
IsoDisco input: Skyline table minimal dataset example.

**Table S3.**
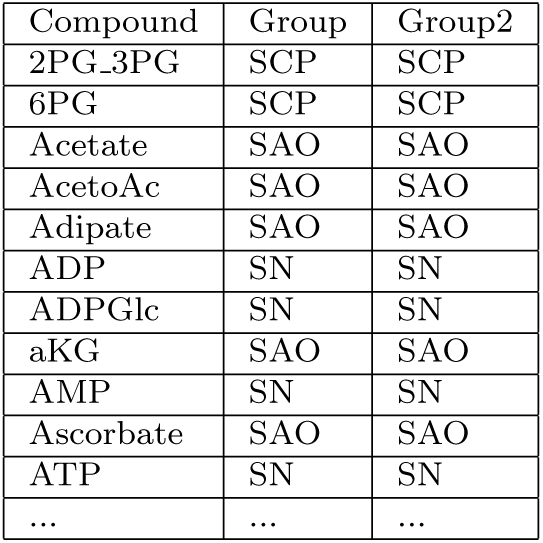
Classification table of metabolites.

**Table S4.** Example of features table for ISselector input.

| **features** | **type** | **unit** | sample1 | sample2 | sample3 |
|---|---|---|---|---|---|
| 2PG_3PG | C12 area | area | 21807032 | ... | ... |
| 6PG | C12 area | area | 2144902 | ... | ... |
| ADP | C12 area | area | 260253568 | ... | ... |
| ADPGlc | C12 area | area | 613545 | ... | ... |
| AMP | C12 area | area | 120451000 | ... | ... |
| ATP | C12 area | area | 131901048 | ... | ... |
| Acetate | C12 area | area | NA | ... | ... |
| 2PG_3PG C13 | C13 area | area | 301808608 | ... | ... |
| 6PG C13 | C13 area | area | 14194748 | ... | ... |
| ADP C13 | C13 area | area | 148164000 | ... | ... |
| ADPGlc C13 | C13 area | area | 1636283 | ... | ... |
| AMP C13 | C13 area | area | 53635952 | ... | ... |
| ATP C13 | C13 area | area | 310333632 | ... | ... |
| Acetate C13 | C13 area | area | NA | ... | ... |
| 2PG_3PG | C12/C13 ratios | <sup>12</sup>C_per_<sup>13</sup>C | 0.0723 | ... | ... |
| 6PG | C12/C13 ratios | <sup>12</sup>C_per_<sup>13</sup>C | 0.151 | ... | ... |
| ADP | C12/C13 ratios | <sup>12</sup>C_per_<sup>13</sup>C | 1.76 | ... | ... |
| ADPGlc | C12/C13 ratios | <sup>12</sup>C_per_<sup>13</sup>C | 0.375 | ... | ... |
| AMP | C12/C13 ratios | <sup>12</sup>C_per_<sup>13</sup>C | 2.25 | ... | ... |
| ATP | C12/C13 ratios | <sup>12</sup>C_per_<sup>13</sup>C | 0.425 | ... | ... |
| Acetate | C12/C13 ratios | <sup>12</sup>C_per_<sup>13</sup>C | NA | ... | ... |

**Table S5.**
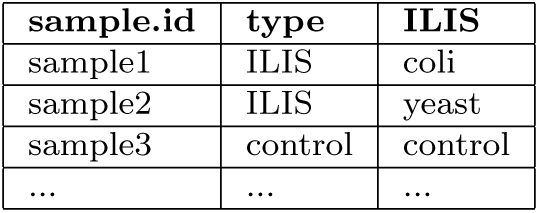
Example of metadata table for ISselector input.

**Table S6.** Table for standard range of each metabolite depending on the internal standard used.

| **features** | **Class** | **limit** | **ilis** | **value** |
|---|---|---|---|---|
| 2PG_3PG | SCP | min | yeast | 0.28663 |
| 6PG | SCP | min | yeast | 1.4616 |
| Adipate | SAO | min | yeast | 0.0099472 |
| 2PG_3PG | SCP | max | yeast | 10.385 |
| 6PG | SCP | max | yeast | 55.086 |
| Adipate | SAO | max | yeast | 0.1723 |
| 2PG_3PG | SCP | min | bacteria | 0.071959 |
| 6PG | SCP | min | bacteria | 2.659 |
| Adipate | SAO | min | bacteria | 0.016215 |
| 2PG_3PG | SCP | max | bacteria | 2.497 |
| 6PG | SCP | max | bacteria | 93.874 |
| Adipate | SAO | max | bacteria | 0.20537 |

**Fig. S1.**
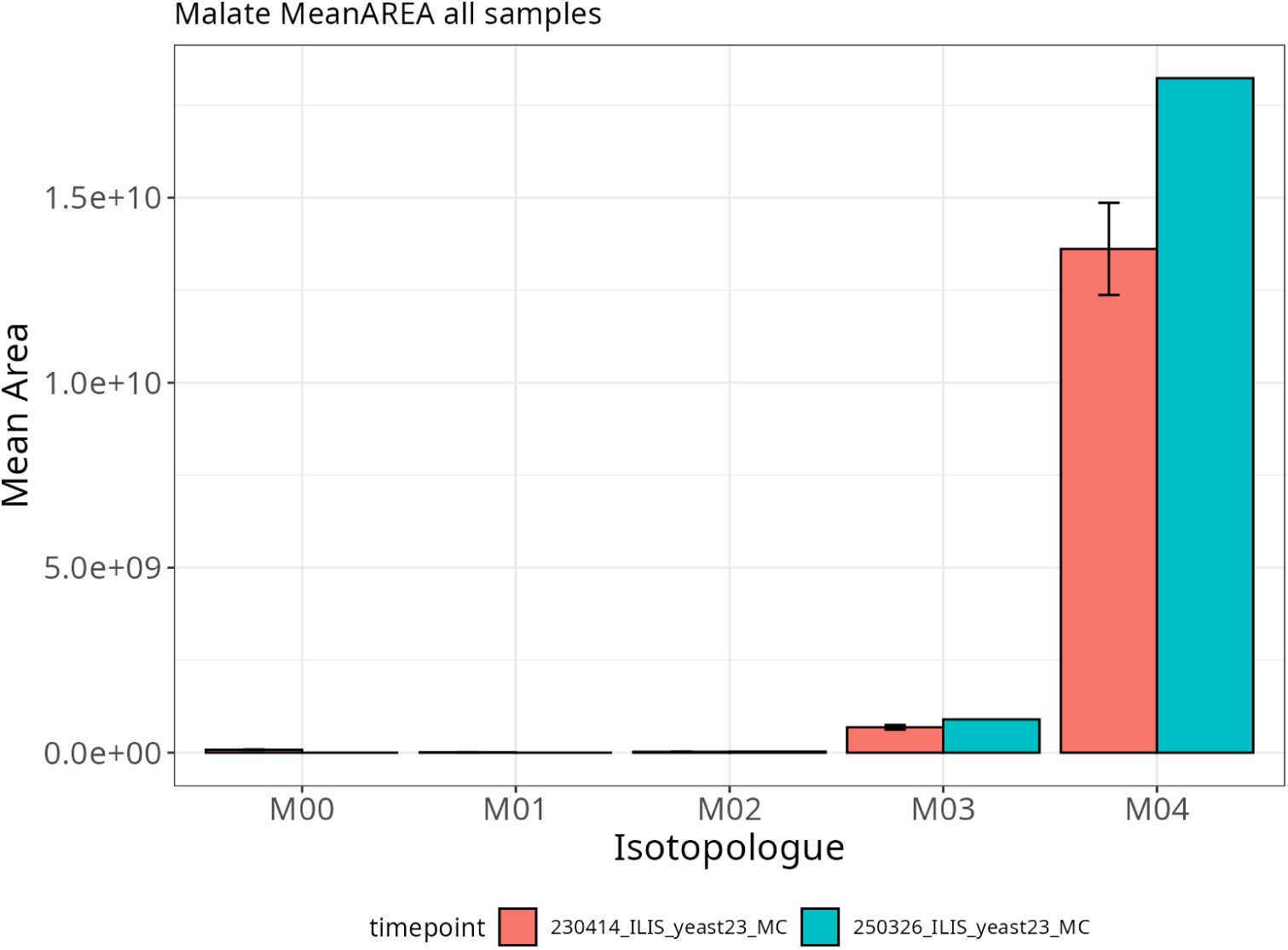
Multiple timepoint barplot showing evolution of isotopic distribution of Malate in ^13^C-yeast ILIS between 2023 and 2025.

## S1 Material et Method (for Use Case samples ISselector)

### Production of a fully labelled metabolome that can be used as an ^13^C-bio-ILIS

Fully labelled ^13^C bio-ILIS were produced using the technique of Wu et al. 2005 [1]. In this study, two ^13^C bio-ILIS were produced: *Escherichia coli* bacteria extract and *Saccharomyces cerevisiae* yeast extract.

For yeast ^13^C bio-ILIS, *Saccharomyces cerevisiae* Ethanol Red from Lesaffre Advanced Fermentations was cultivated on a synthetic medium containing (*NH*_4_)_2_*SO*_4_ (6 g/L), *KH*_2_*PO*_4_ (9 g/L), *MgSO*_4_ *· H*_2_*O* (1 g/L), *CaCl*_2_ *·* 2*H*_2_*O* (22.5 mg/L), *Na*_2_*EDTA ·* 2*H*_2_*O* (60 mg/L), *FeSO*_4_ *·* 7*H*_2_*O* (15 mg/L), *MnCl*_2_ *·* 4*H*_2_*O* (3 mg/L), *ZnSO*_4_ *·* 7*H*_2_*O* (4.5 mg/L), *CuSO*_4_ *·* 5*H*_2_*O* (0.3 mg/L), *CoCl*_2_ *·* 6*H*_2_*O* (0.9 mg/L), *Na*_2_*MoO*_4_*·*2*H*_2_*O* (4 mg/L), *H*_3_*BO*_3_ (1 mg/L), KI (0.1mg/L), myo-inositol (10 mg/L), calcium pantothenate (4 mg/L), thiamine hydrochloride (4 mg/L), pyridoxal hydrochloride (4 mg/L), nicotinic acid (4 mg/L), 4-aminobenzoic acid (0.8 mg/L) and D-biotin (4 mg/L), and [U-^13^C_6_]-D-glucose at pH=5.

Cultivation was realized in fedbatch mode thanks to SOFerm platform on TBI in Toulouse. Biomass sampling were performed when OD600nm=12.5 was reached. 1L of cultivation were pelleted by centrifugation (5 minutes at 4000 rpm) and then washed with 40 mL of 0.9% of NaCl with 0.2 g/L of [U-^13^C_6_]-D-glucose. After a second centrifugation (5 minutes at 4000 rmp) cell pellet was extract with 2L of sampling solution at -20*^◦^*C (40% of acetonitrile, 40% of methanol, 20% of water and 125 mL of formic acid) and evaporated overnight. Cell pelet was resuspended in 500 mL of water, and after a sonication and centrifugation step, the supernatant corresponding to the yeast ^13^C bio-ILIS was aliquoted and placed at -70*^◦^*C.

For bacteria ^13^C bio-ILIS, *Escherichia coli* BW 25113 from Dharmacon™ was cultivated on a synthetic medium containing 3.48 g/L *Na*_2_*HPO*_4_ *·* 12*H*_2_0, 0.606 g/L *KH*_2_*PO*_4_, 0.51 g/L NaCl, 2.04 g/L *NH*_4_*Cl*, 0.098 g/L *MgSO*_4_, 4.38 mg/L *CaCl*_2_, 15 mg/L *Na*_2_*EDTA ·* 2*H*_2_*O*, 4.5 mg/L *ZnSO*_4_ *·* 7*H*_2_*O*, 0.3 mg/L *CoCl*_2_ *·* 6*H*2*O*, 1 mg/L *MnCl*_2_ *·* 4*H*_2_*O*, 1 mg/L *H*_3_*BO*_3_, 0.4 mg/L *Na*_2_*MoO*_4_ *·* 2*H*_2_*O*, 3 mg/L *FeSO*_4_ *·* 7*H*_2_*O*, 0.3 mg/L *CuSO*_4_ *·* 5*H*_2_*O*, 0.1 g/L thiamine and 5 g/L of [U-^13^C_6_]-D-glucose at pH=7.

Cultivation was realized in batch cultivation and biomass sampling was realized using fast filtration method (Millard et al. 2014 [2]), between OD=2.25 and OD=3.9. In total, 160 filters of 2.5 mL of whole broth were first washed with NaCl 0.9% and 0.5 g/L of [U-^13^C_6_]-D-glucose and directly extract in 800 mL of extraction solution at -20*^◦^*C (40% of acetonitrile, 40% of methanol, 20 % of water and 125 mL of formic acid). After speedvac evaporation, cell pellet was resuspended in 200 mL of water, and centrifuged (5 minutes at 4000 rpm). The supernatant corresponding to the bacteria E. coli ^13^C bio-ILIS was aliquoted and placed at -70*^◦^*C.

### Mammal cell cultivation and sampling

HepG2 cells (HB-8065, ATCC, Manassas, VA), kindly given by N. Cabaton (Toxalim, INRAe, Toulouse), were cultured one week on coverglass in six-well plates. Cells were cultured in Minimum Essential Medium (MEM, Fisher Scientific) supplemented with 10% fetal bovine serum (FBS, CliniScience), 100 U/mL penicillin, and 100 *µ*g/mL streptomycin (Fisher Scientific). The cell number initially plated ranged from 500 000 cells/well. The cells were left to adhere to plates in a monolayer by incubation overnight at 37*^◦^*C in a humidified incubator with 5% *CO*_2_.

The sampling protocol used in this study is adapted from a fast-sampling method for metabolites extraction published by Martano et al. 2015 [3]. Briefly, a coverglass was placed into each well of the six-well plates, and cells were seeded on top. At the end of the treatment period, the six-well plates with adherent cells on the coverglass were placed on a heating block at 37*^◦^*C for mammalian cells. Each coverglass was carefully grabbed and washed in a stirring Milli-Q water bath and then dropped into a cold 4-mL quenching solution with the cells facing upward. A mix of cold (*−*20*^◦^*C) acetonitrile, methanol, and Milli-Q water with 125mM formic acid (2:2:1 v/v) was used as a quenching solution. Then, a cell scraper was used to recover the cells from the coverglass, and the cell suspension was pipetted into a 15 mL centrifugation tube. Finally, the suspension was sonicated for 30 s and subsequently incubated for 15 min on ice, followed by 30 min in liquid nitrogen. Samples were then evaporated.

The samples are then solubilized in 100 *µ*L of milliQ water, vortexed, and centrifuged. The supernatants are transferred to a MS analysis vial with an insert and a pre-pierced and cap. The mammalian cell samples are either: undiluted (n=3), diluted (50:50, v:v) with milliQ water (n=3), diluted (50:50, v:v) with ^13^C-bacteria ILIS (n=3), diluted (50:50, v:v) with ^13^C-yeast ILIS (n=3).

### Metabolomic analysis and data processing of central and energetical metabolism by ionic chromatography coupled to high-resolution mass spectrometry

This protocol describes the quantitative and 13C-isotopic profile analysis of intracellular metabolites by Ion Chromatography coupled to High Resolution Mass Spectrometry. The analyses were carried out on a liquid anion exchange chromatography Dionex™ ICS-5000+ Reagent-Free™ HPIC™ (Thermo Fisher Scientific™, Sunnyvale, CA, USA) system, coupled to a Thermo Scientific™ QExactive+™ mass spectrometer (Thermo Fisher Scientific, San Jose, CA, USA) equipped with a heated electrospray ionization probe. Analytes were separated within 50 min, using a linear KOH gradient elution applied to an IonPac AS11-HC column (250 x 2 mm, Dionex) equipped with an AG11-HC guard column (50 x 2 mm, Dionex) at a flow rate of 0.38 ml/min. The gradient program was following: equilibration with 7 mM KOH during 1.0 min; then KOH ramp from 7 to 15 mM, 1–9.5 min; constant concentration 10.5 min; ramp to 45 mM in 10 min; ramp to 70 mM in 3 min; ramp to 100 mM in 0.1 min; constant concentration 8.9 min; drop to 7 mM in 0.5 min; and equilibration at 7 mM KOH for 7.5 min. The column and autosampler temperatures were thermostated at 25*^◦^*C and 4*^◦^*C, respectively. The injected sample volume was 15 *µ*l.

Mass detection was carried out in a negative electrospray ionization mode at a resolution of 70 000 (at 400 m/z) in full-scan mode, with the following source parameters: the capillary temperature was 350*^◦^*C, the source heater temperature, 300*^◦^*C, the sheath gas flow rate, 50 a.u. (arbitrary unit), the auxiliary gas flow rate, 5 a.u., the S-Lens RF level, 60%, and the source voltage, 2.75 kV. Data acquisition was performed using Thermo Scientific Xcalibur software. MS analysis was performed in Full Scan mode. Metabolites were determined by extracting the exact mass with a tolerance of 10 ppm.

Data processing: data was extracted with Skyline software v25.1.0.142. Matrix characterization and ^13^C-bio-ILIS choice were processed with ISPickR v1.4.3.

### Metabolomic analysis and data processing of amino acids by liquid chromatography coupled to high-resolution mass spectrometry (for ^13^C-bio-ILIS characterization)

Equipment used for analysis: The analyses were carried out on liquid chromatography coupled to high resolution mass spectrometry platform composed of a Thermo Scientific™ Vanquish™ Focused UHPLC Plus system, coupled to a Thermo Scientific™ LTQ Orbitrap Velos mass spectrometer (Thermo Fisher Scientific, San Jose, CA, USA) equipped with a heated ESI probe.

Amino acids were separated on a PFPP column (150 × 2.1 mm i.d., particle size 5 *µ*m; Supelco Bellefonte, PEN, USA). Solvent A was 0.1% formic acid in H2O and solvent B was 0.1% formic acid in acetonitrile at a flow rate of 250 *µ*L/min. The gradient was adapted from the method used by Boudah et al. 2014 [4] Solvent B was varied as follows: 0 min: 2%, 2 min: 2%, 10 min: 5%, 16 min: 35%, 20 min: 100% and 24 min: 100%. The column was then equilibrated for 6 min at the initial conditions before the next sample was analyzed. The volume of injection was 5 *µ*L. The column was kept at 30*^◦^*C.

Mass detection was carried out in a negative electrospray ionization mode at a resolution of 70 000 (at 200 m/z) in full-scan mode, with the following source parameters: the capillary temperature was 325*^◦^*C, the source heater temperature, 350*^◦^*C, the sheath gas flow rate, 50 a.u., the auxiliary gas flow rate, 10 a.u., the S-Lens RF level, 40%, and the source voltage, 3.5 kV. MS analysis was performed in Full Scan mode. Data acquisition was performed using Thermo Scientific Xcalibur software. Metabolites were determined by extracting the exact mass with a tolerance of 10 ppm.

Data processing: data was extracted with Skyline software v25.1.0.142. Matrix characterization was processed with ISPickR v1.4.3.

### Metabolomic analysis and data processing of co-enzymes A by liquid chromatography coupled to high-resolution mass spectrometry (for ^13^C-bio-ILIS characterization)

The analyses were carried out on an liquid chromatography coupled to high resolution mass spectrometry platform composed of a Thermo Scientific™ Vanquish™ Focused UHPLC Plus system, coupled to a Thermo Scientific™ Q Exactive™ Plus mass spectrometer (Thermo Fisher Scientific, Waltham, MA).

The sample analysis of short-polar Acyl-CoA thioesters was performed on a Phenomenex KINETEX column, 100 mm × 3.0 mm; 1.7 um. The column was kept at 25*^◦^*C and the flow rate were set to 0.35 mL/min. The solvent system consisted of (A) 25 mM ammonium formate in water, pH 8.0 and (B) MeOH. The gradient program was following: starting with 2% B during 2 min, increasing up to 25% B in 21 min, at 23.1 min increasing up to 95% B and keeping for 5 min for column cleaning, within 0.1 min the return to the initial condition and 8 min equilibration of the column. The injected sample volume was 5 *µ*L and autosampler temperature, 4*^◦^*C.

Mass detection was carried out in a positive electrospray ionization mode. The settings of the mass spectrometer were as follows: spray voltage 4.5 kV, capillary and desolvation temperature were 320 and 350*^◦^*C respectively, maximum injection time 50ms. Nitrogen was used as sheath gas (pressure 55 units) and auxiliary gas (pressure 10 units). The automatic gain control (AGC) was set at 1e6 and a resolution of 70 000 from m/z 300 to 1500. MS analysis was performed in Full Scan mode. Data acquisition was performed using Thermo Scientific XCalibur software. Metabolites were determined by extracting the exact mass with a tolerance of 10 ppm.

Data processing: data was extracted with Skyline software v25.1.0.142. Matrix characterization was processed with ISPickR v1.4.3.

## List of supplementary results (zip files)

- **Supp data S2**: 13C-yeast-ILIS characterization results on central and energetical metabolism (file: Supp_data2_13C-yeast-ILIS_IsoDisco_outputs.zip)
- **Supp data S3**: 13C-bacteria-ILIS characterization results on central and energetical metabolism analyses (file: Supp_data3_13C-bacteria_ILIS_IsoDisco_outputs.zip)
- **Supp data S4**: Mammalian biological cells characterization results (file: Supp_data4_12C-mamm_biological_sample_IsoDisco_outputs.zip)
- **Supp data S5**: Complete characterization of bacteria and yeast ILIS (central and energetical metabolism, coenzymes A and amino acids) (Supp_data5_characterisation_MC_AA_CoA.zip)
- **Supp data S6**: List of metabolites with abbreviations (Supp_data_metabolites_abbreviations.xlsx)

