## Supplementary figures and images for "ISpickR: A Shiny-based tool for characterizing and selecting Isotopically Labelled Internal Standards for mass-spectrometry-driven metabolomic quantification"

### AREA_MEP_GPP.png

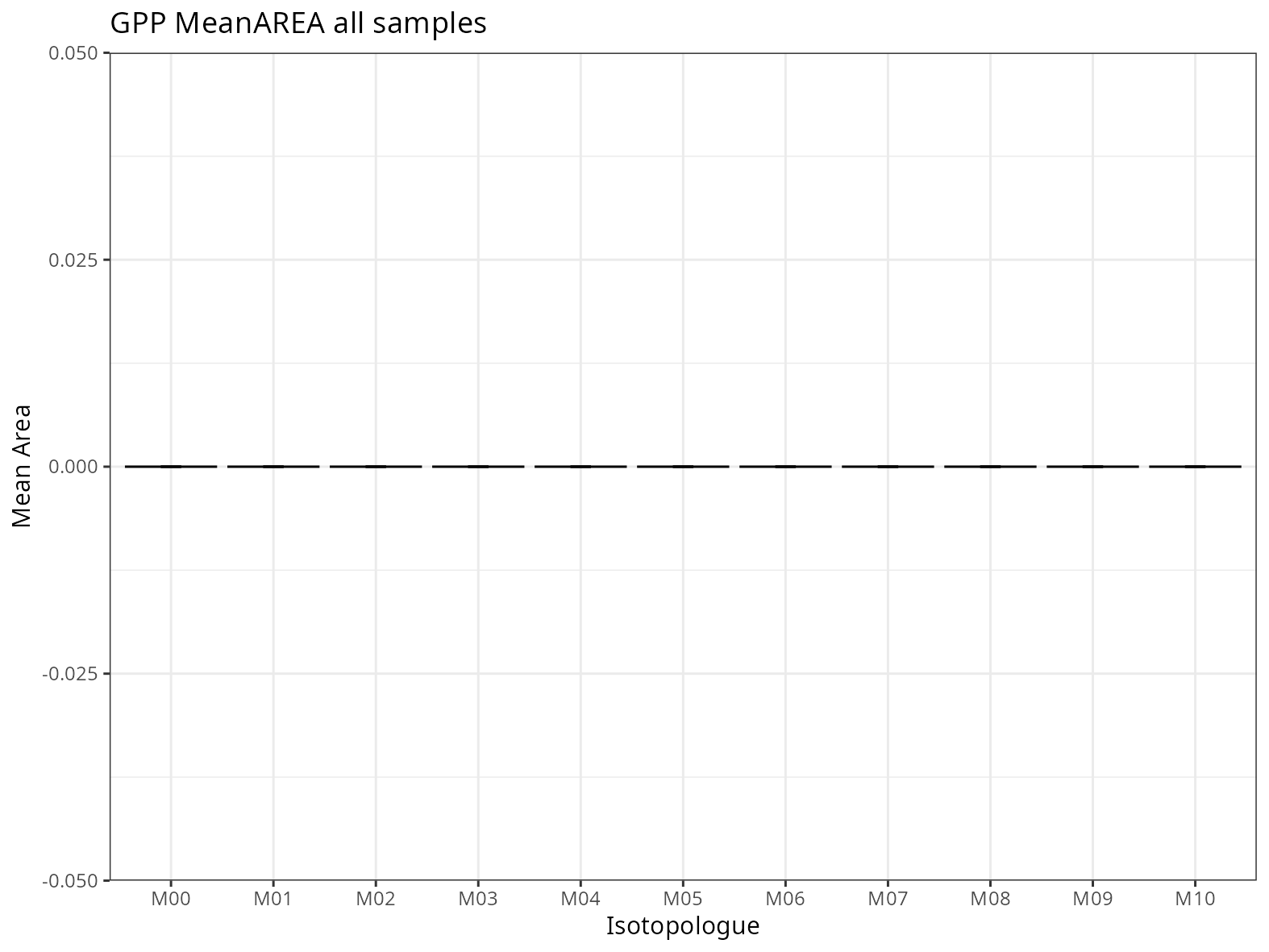

### AREA_MEP_HDMAPP.png

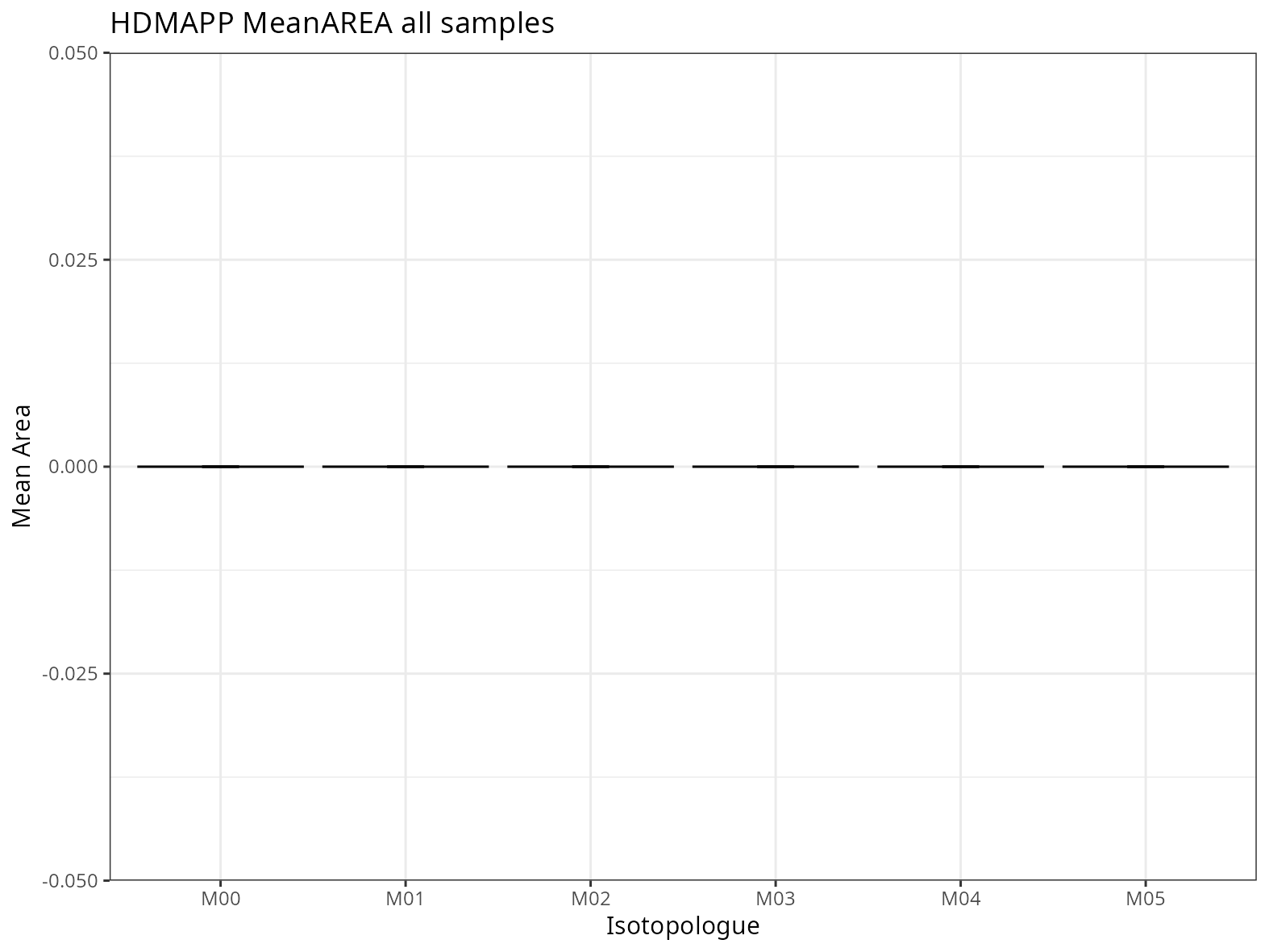

### AREA_MEP_IPP_DMAPP.png

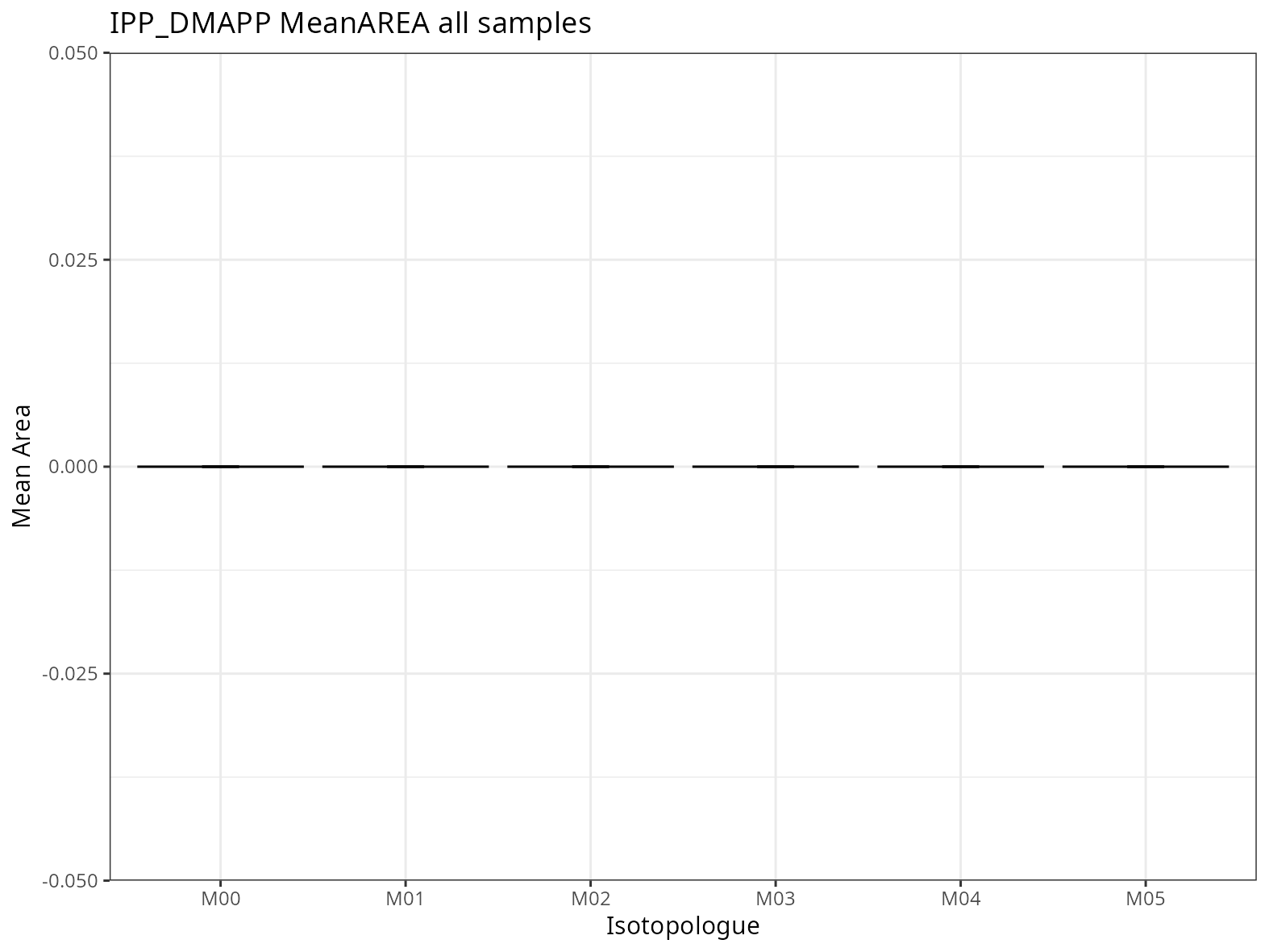

### AREA_MEP_MVA.png

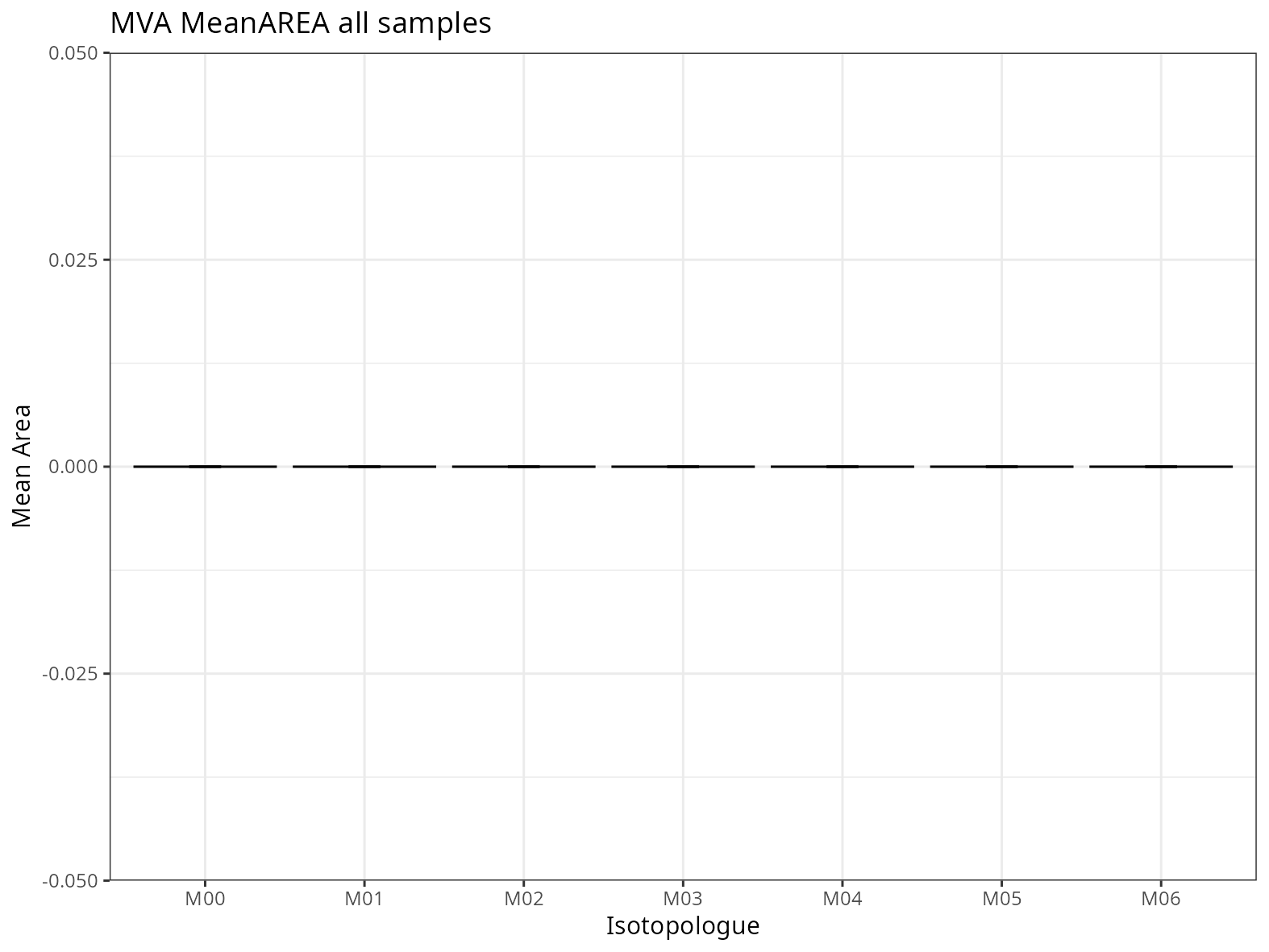

### AREA_Others_GlucLac.png

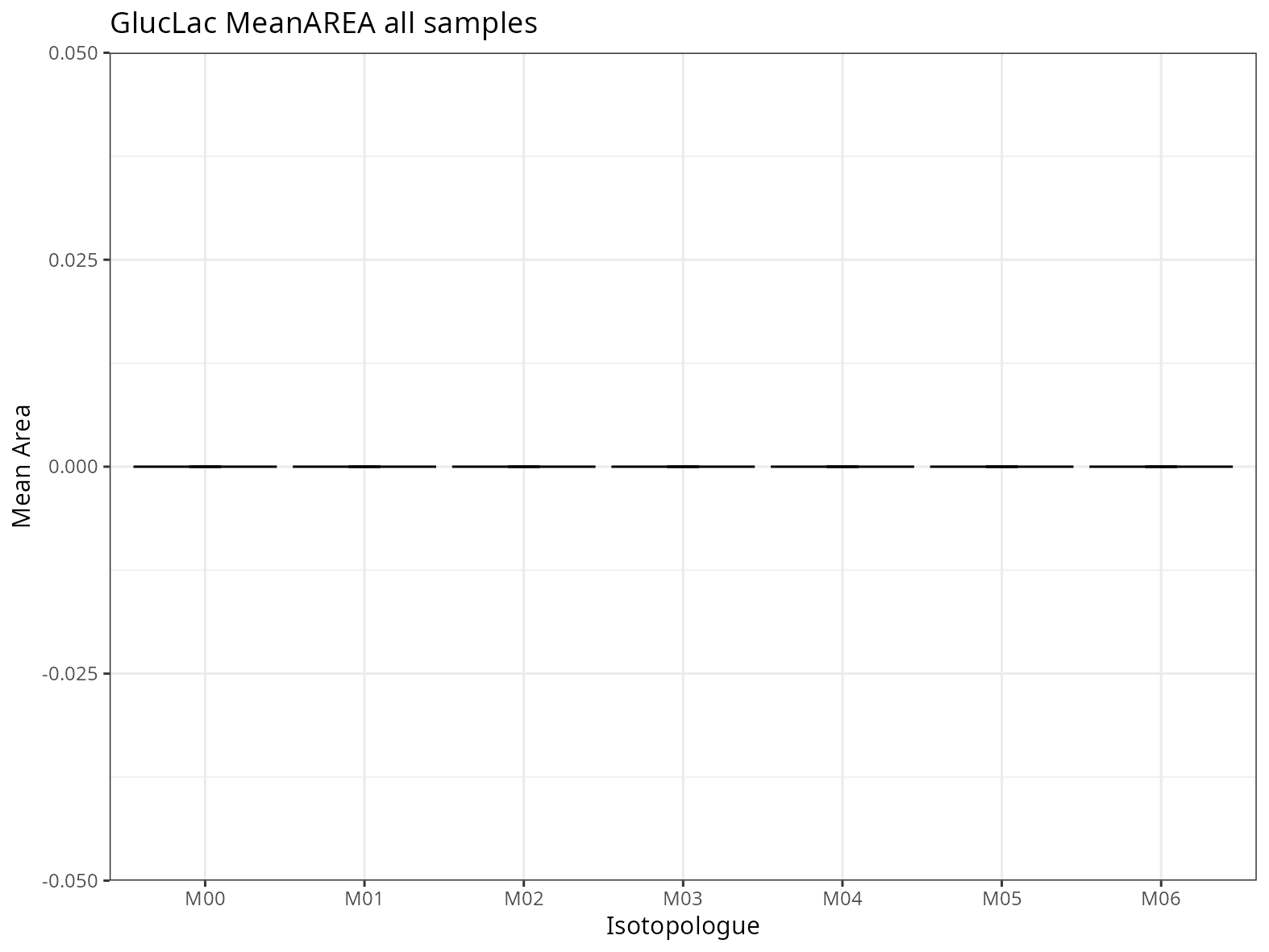

### AREA_Others_Glucose.png

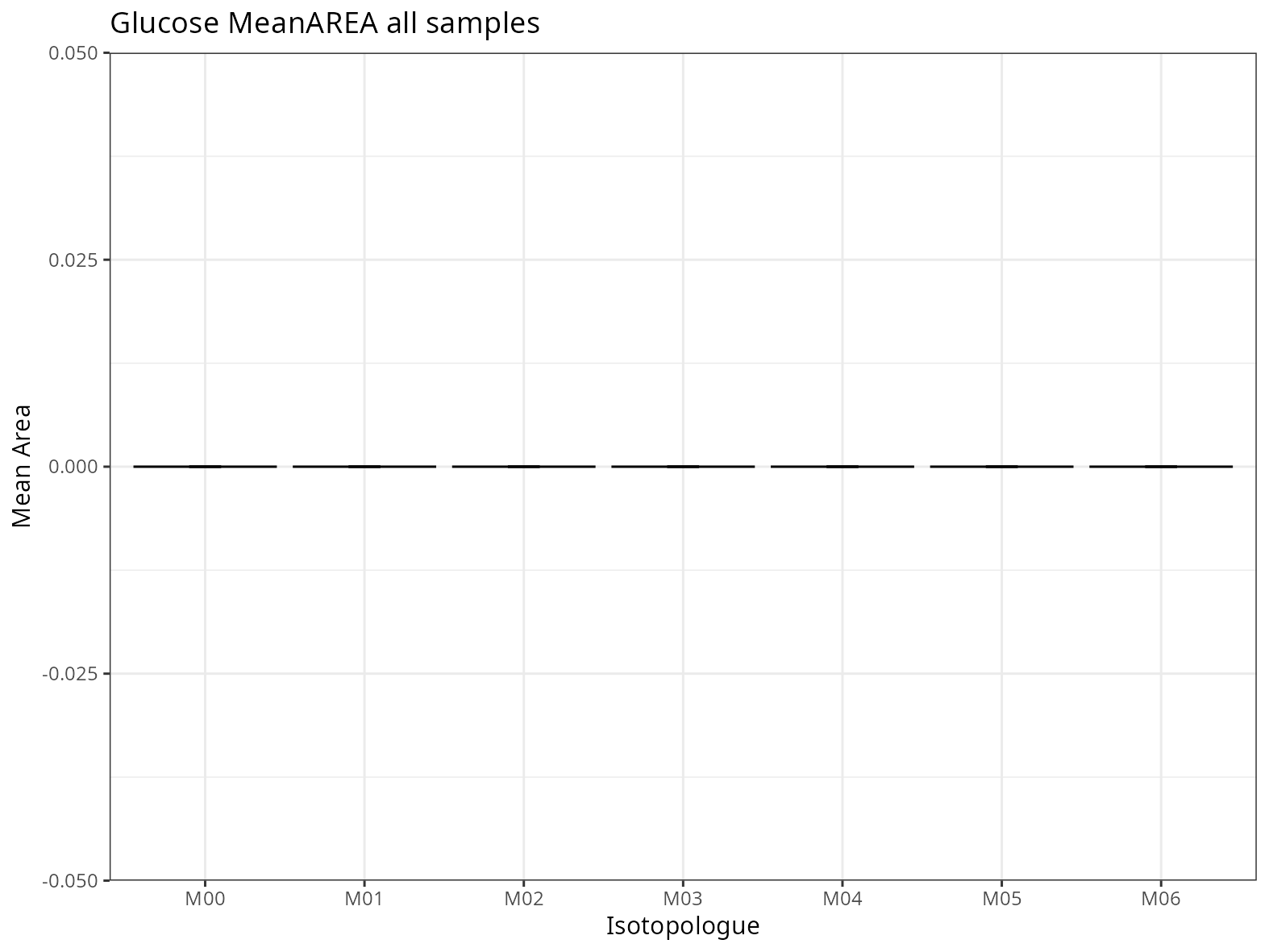

### AREA_Others_Ketoleucine.png

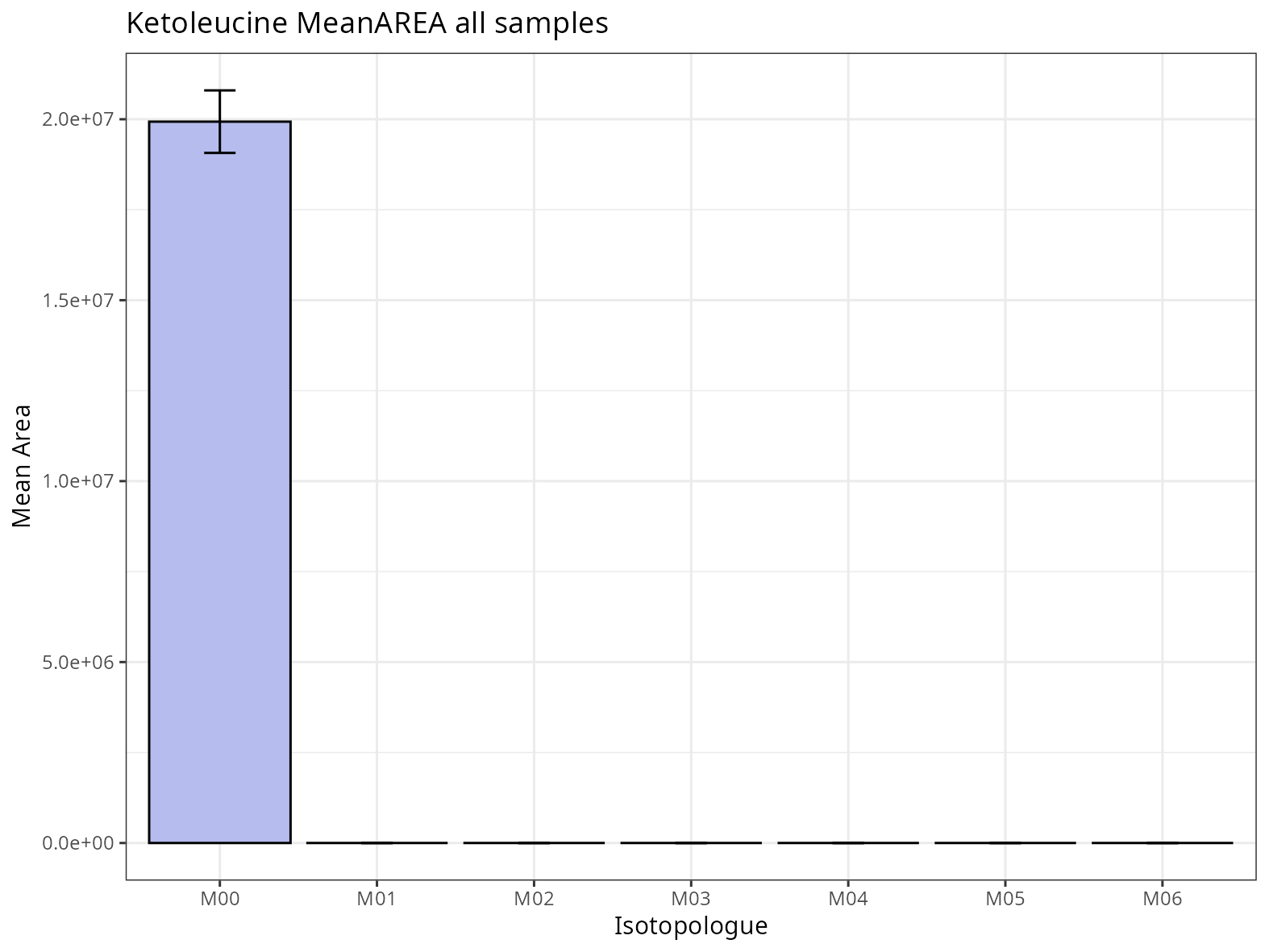

### AREA_Others_Ribose.png

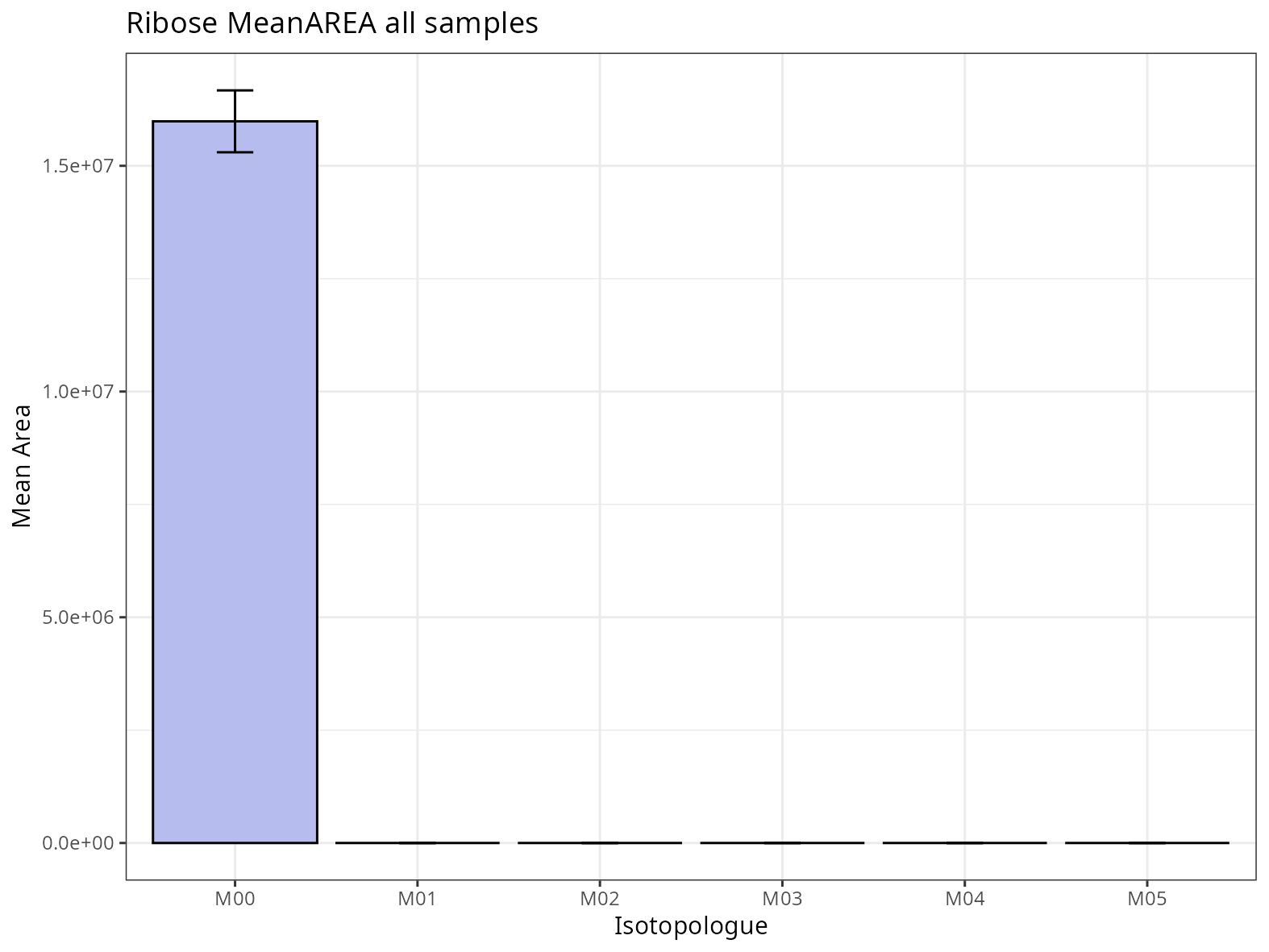

### AREA_SAO_Adipate.png

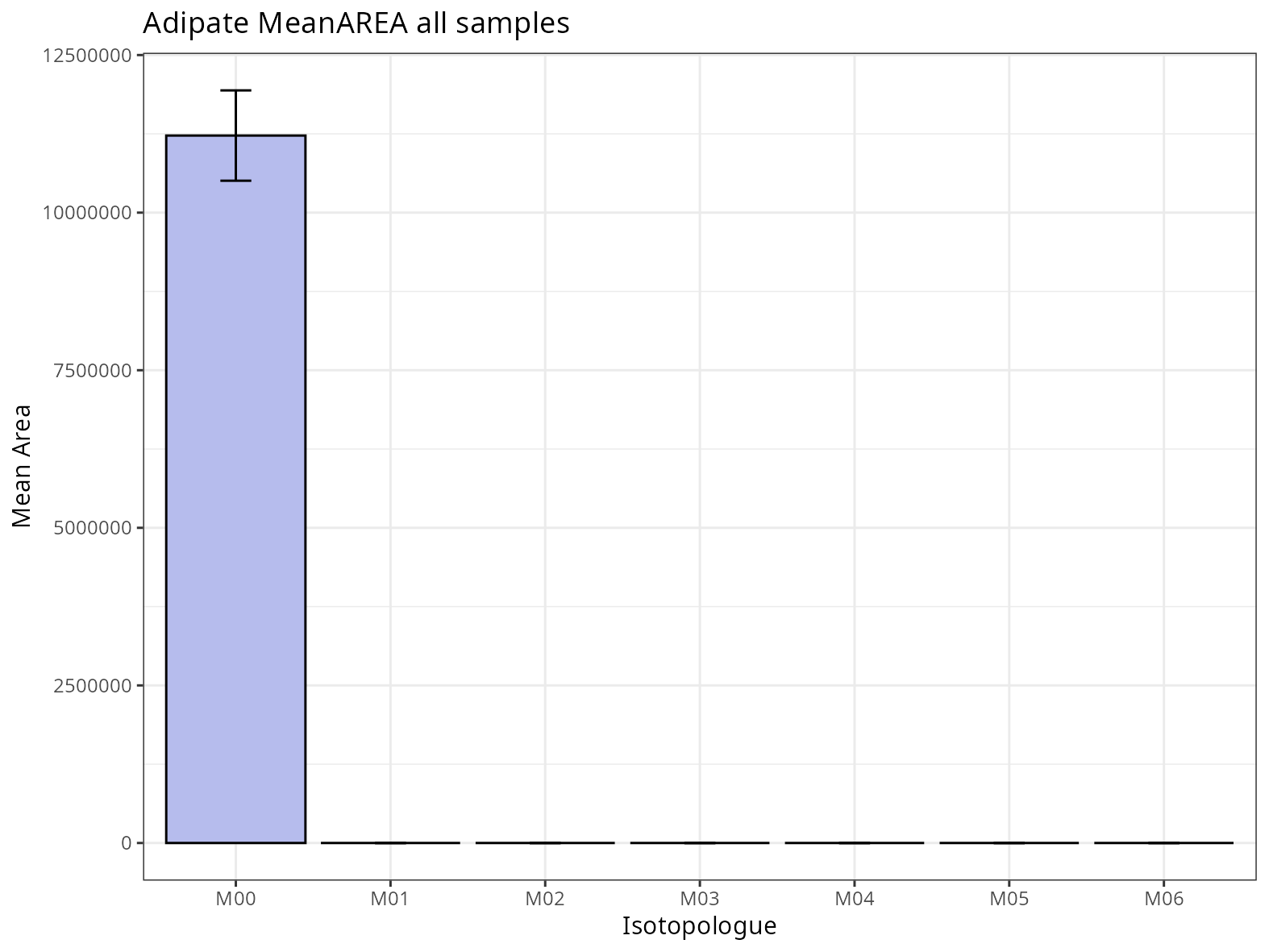

### AREA_SAO_CitIsocit.png

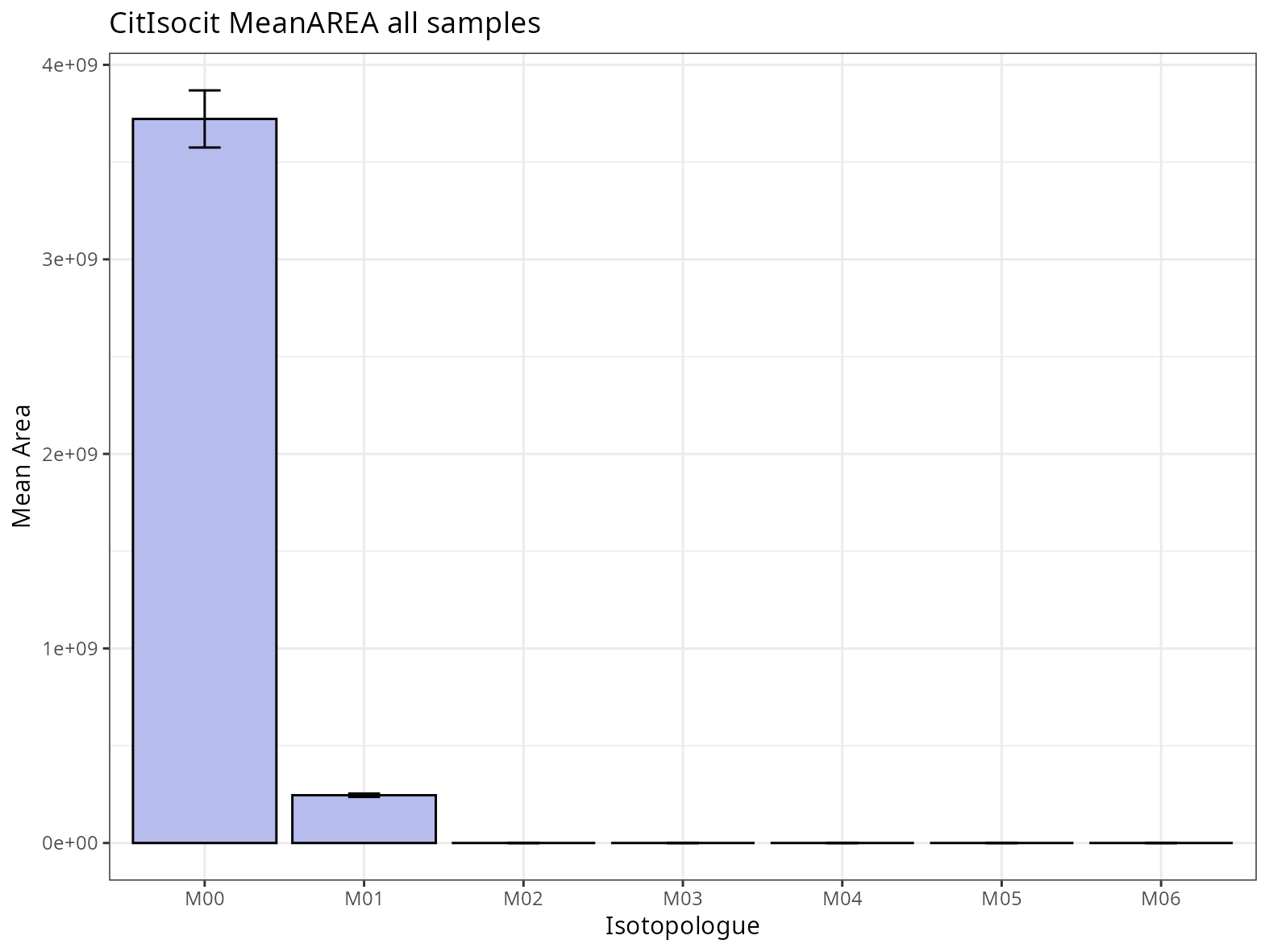

### AREA_SAO_Isocit.png

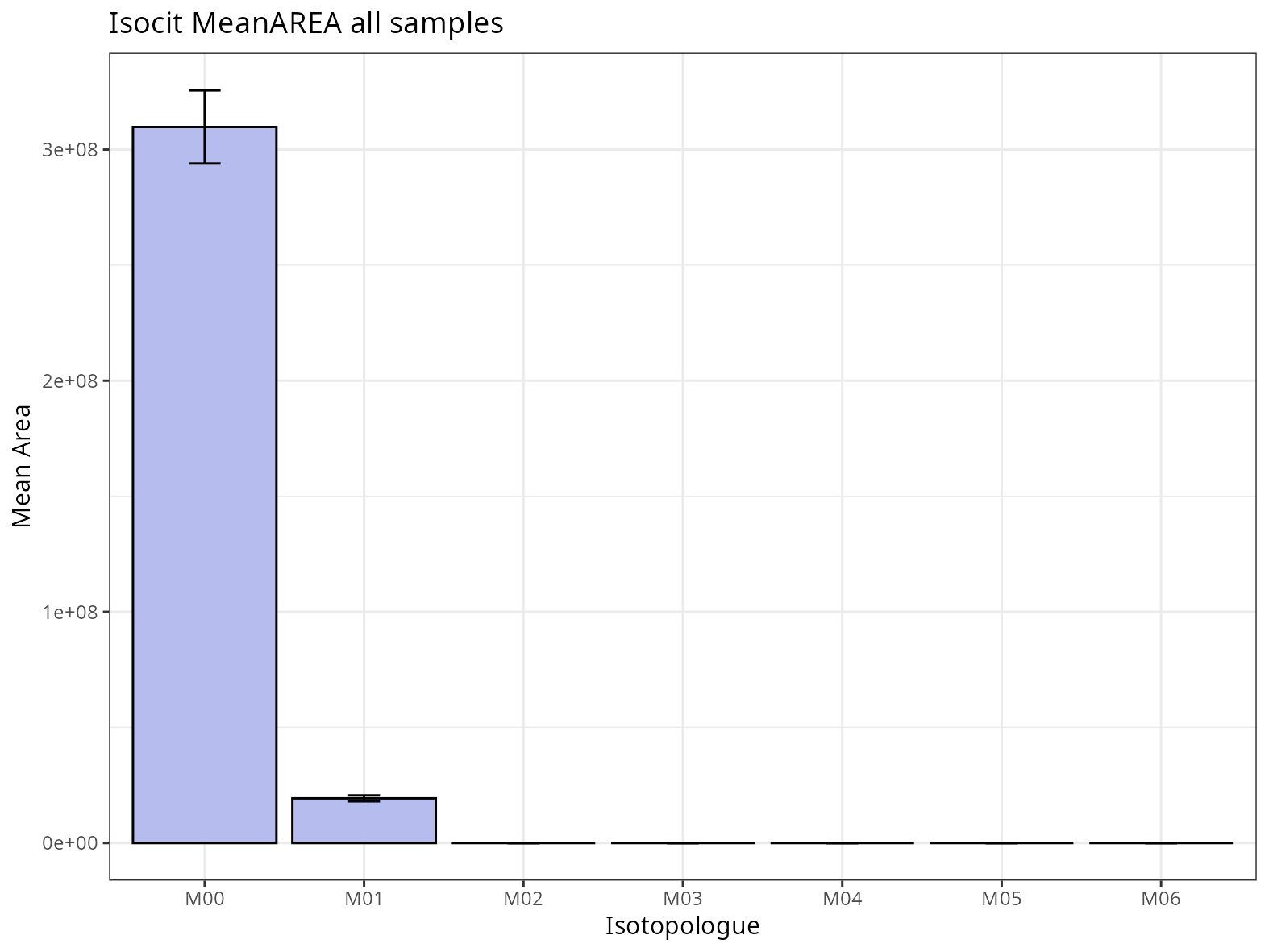

### AREA_SAO_Malate.png

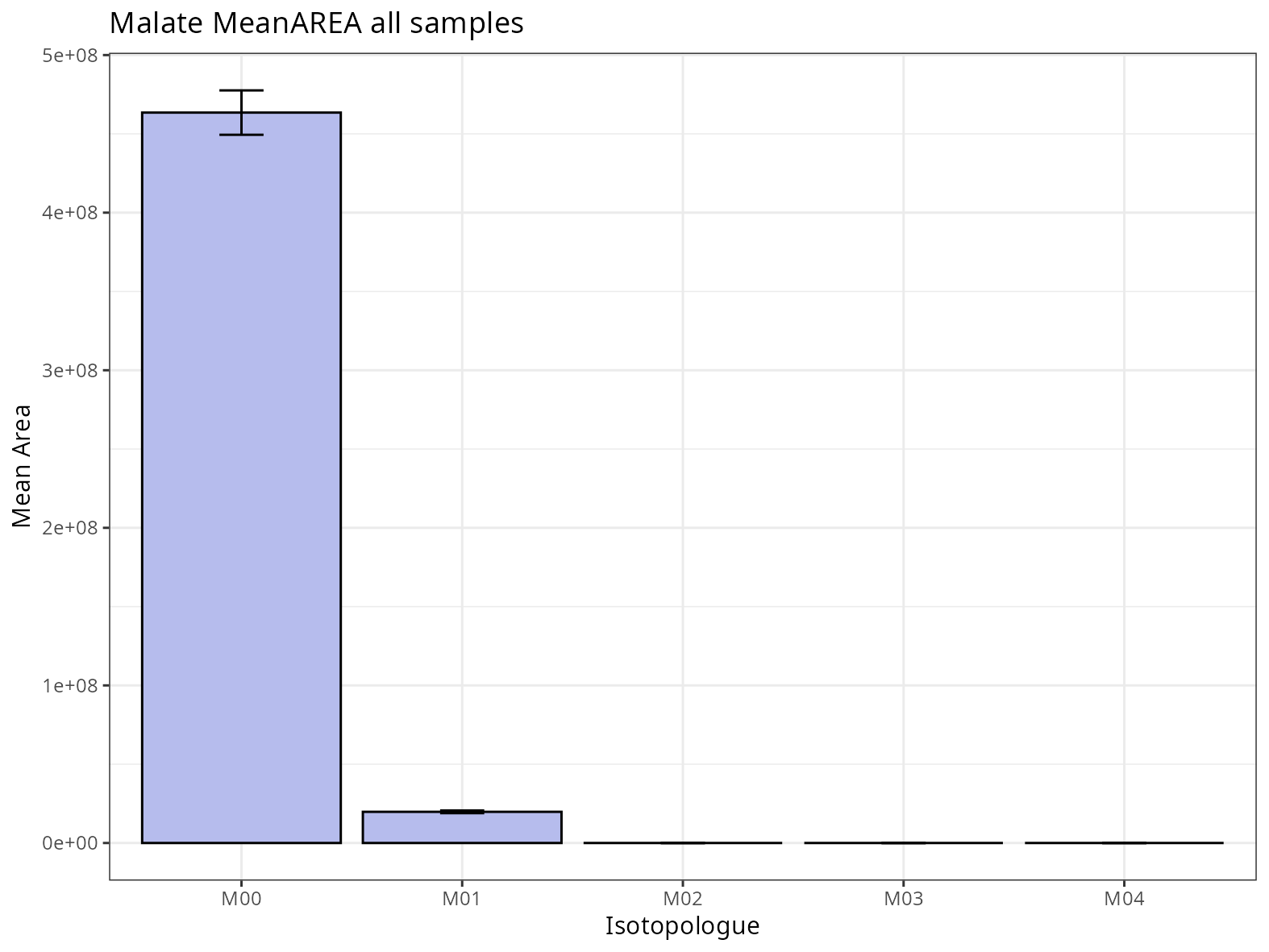

### AREA_SAO_Maleate.png

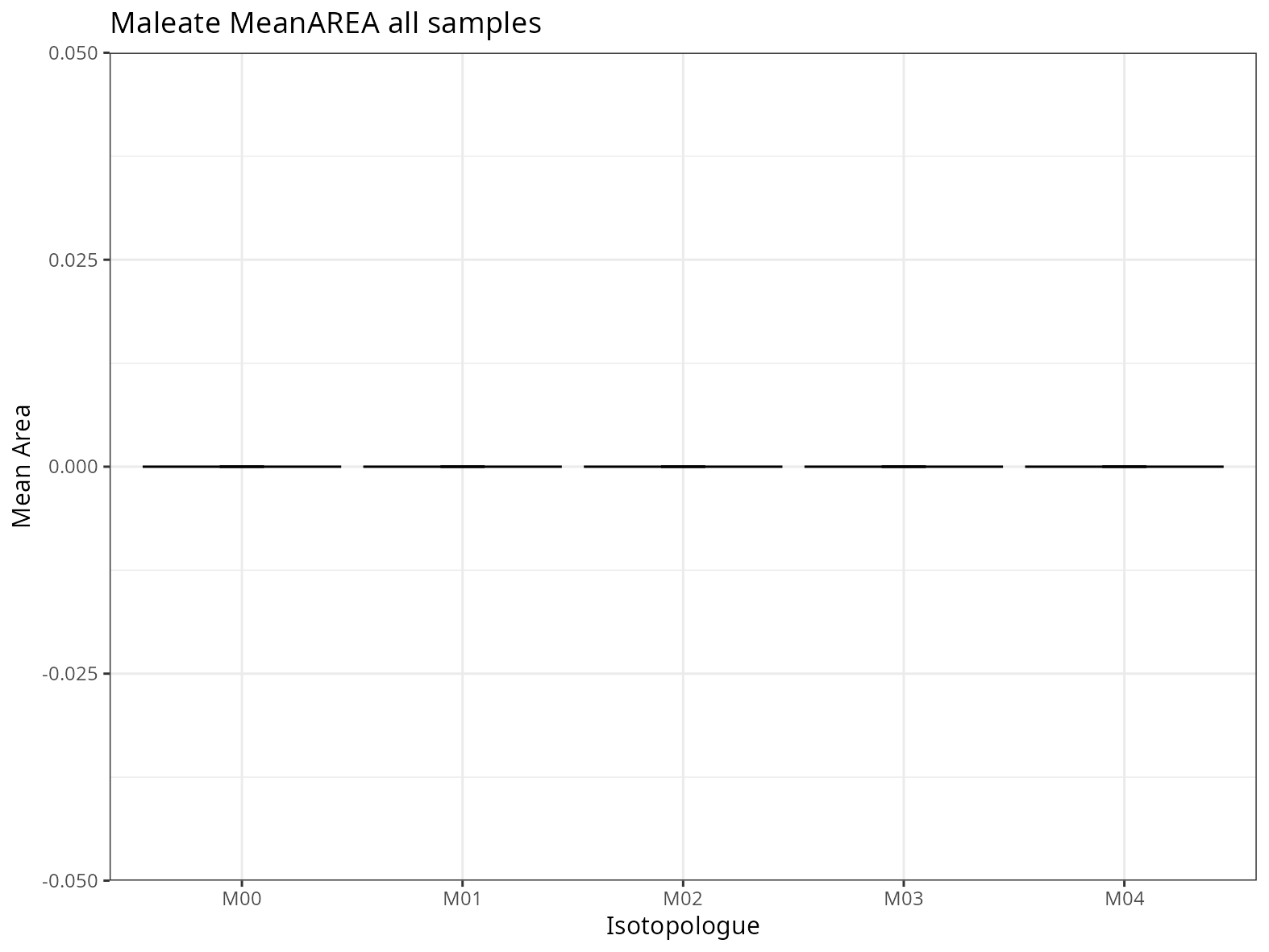

### AREA_SAO_Propionate.png

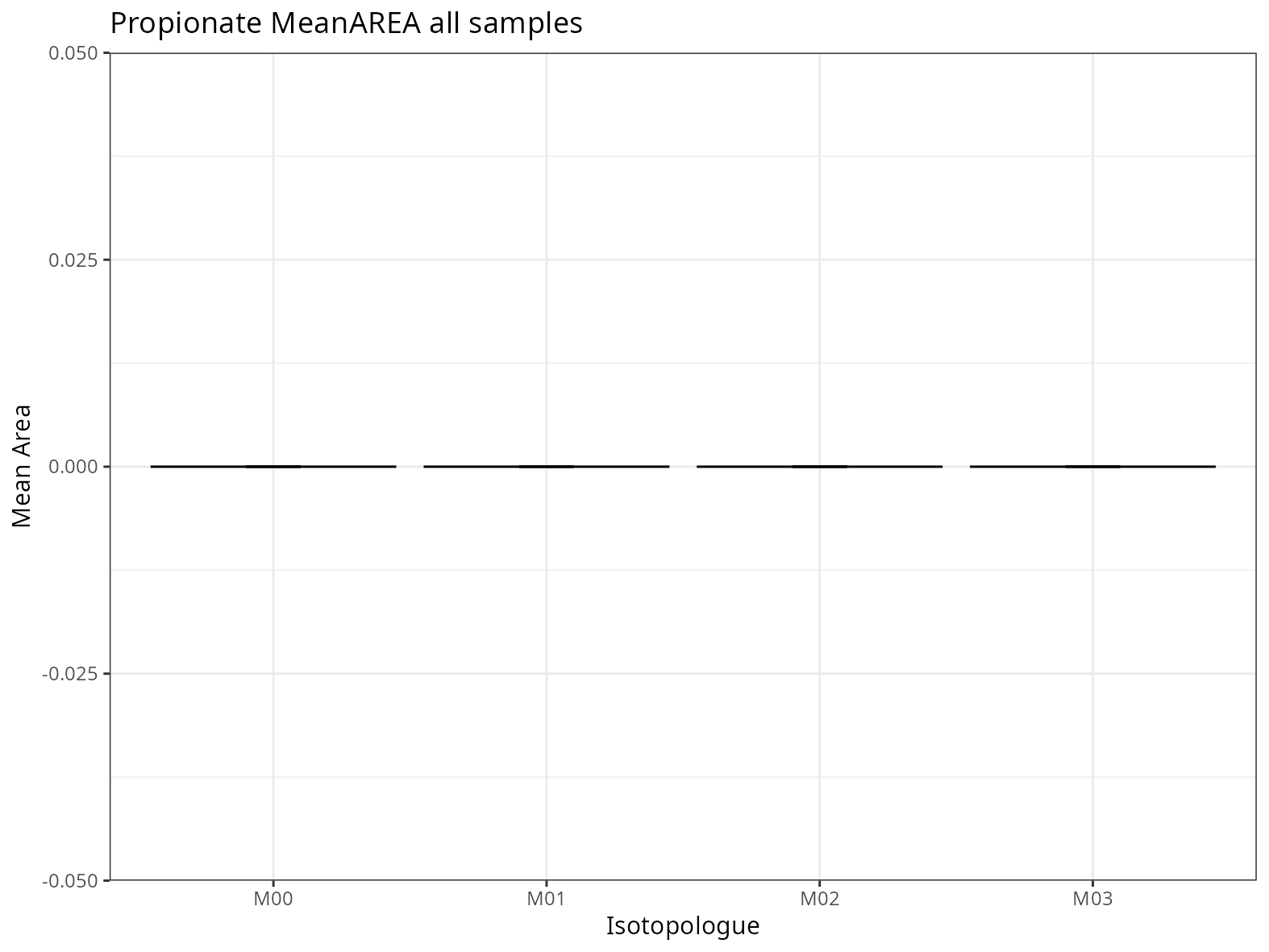

### AREA_SAO_Succ.png

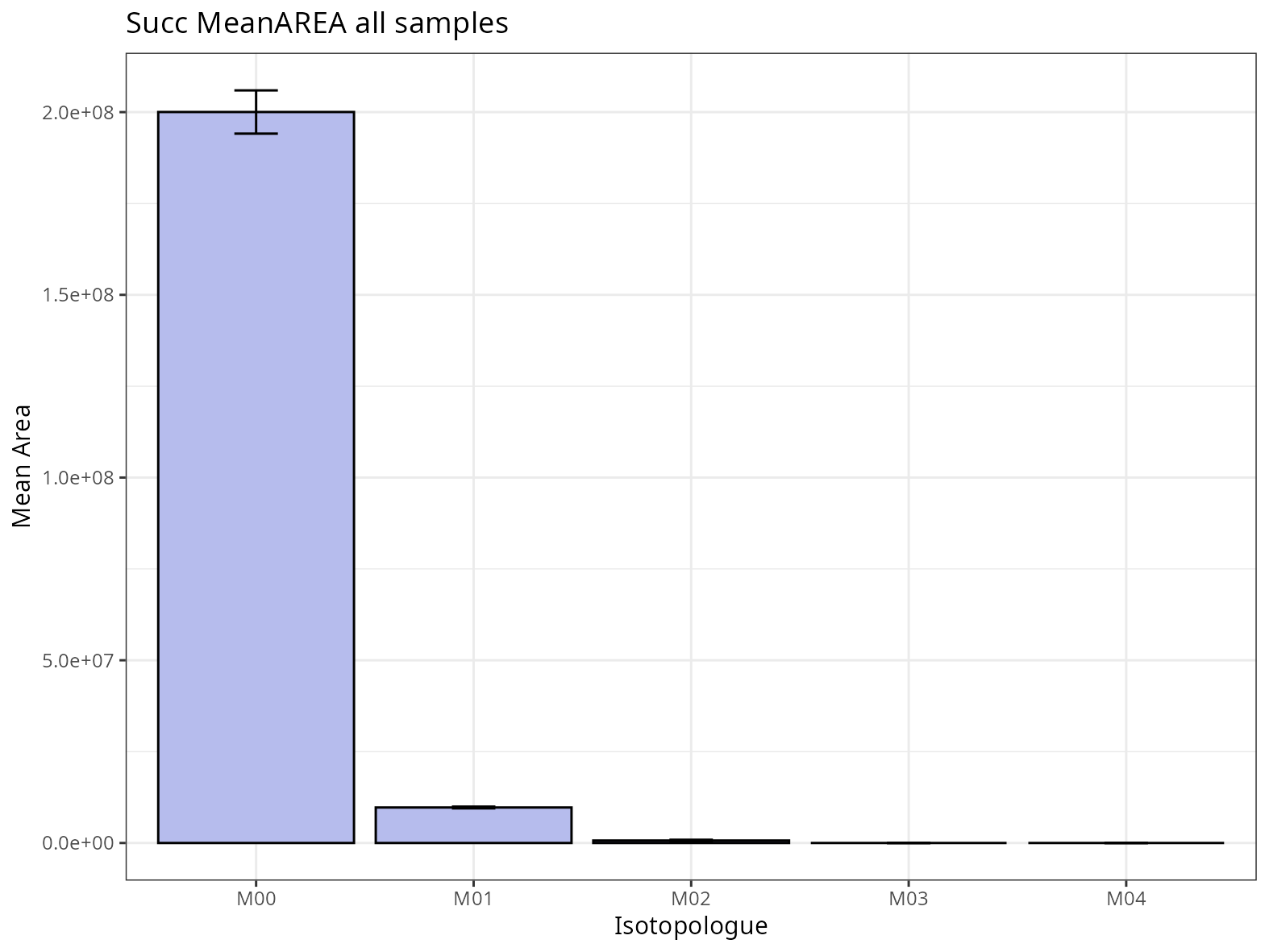

### AREA_SAO_Tartarate.png

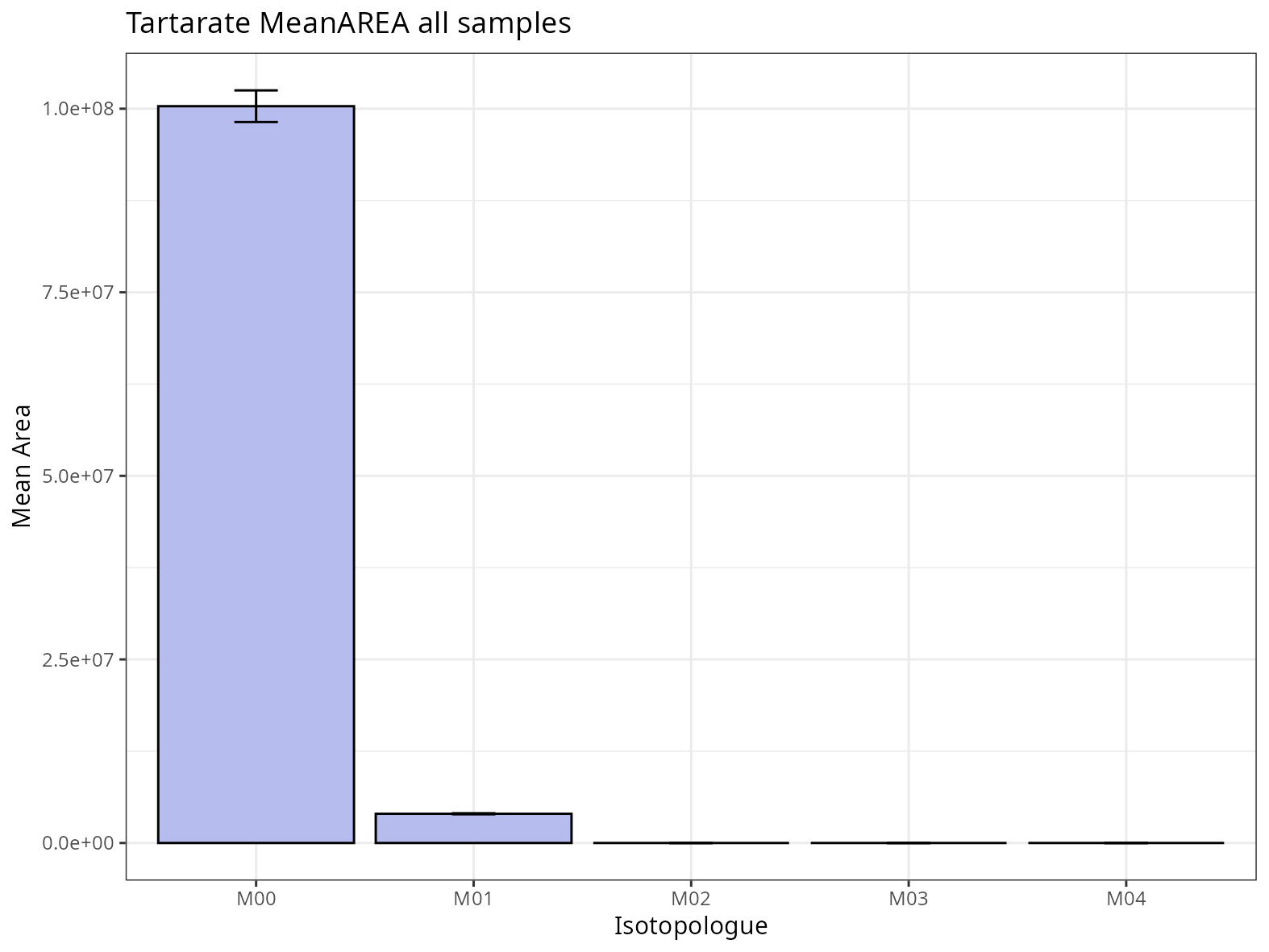

### AREA_SAO_TransAco.png

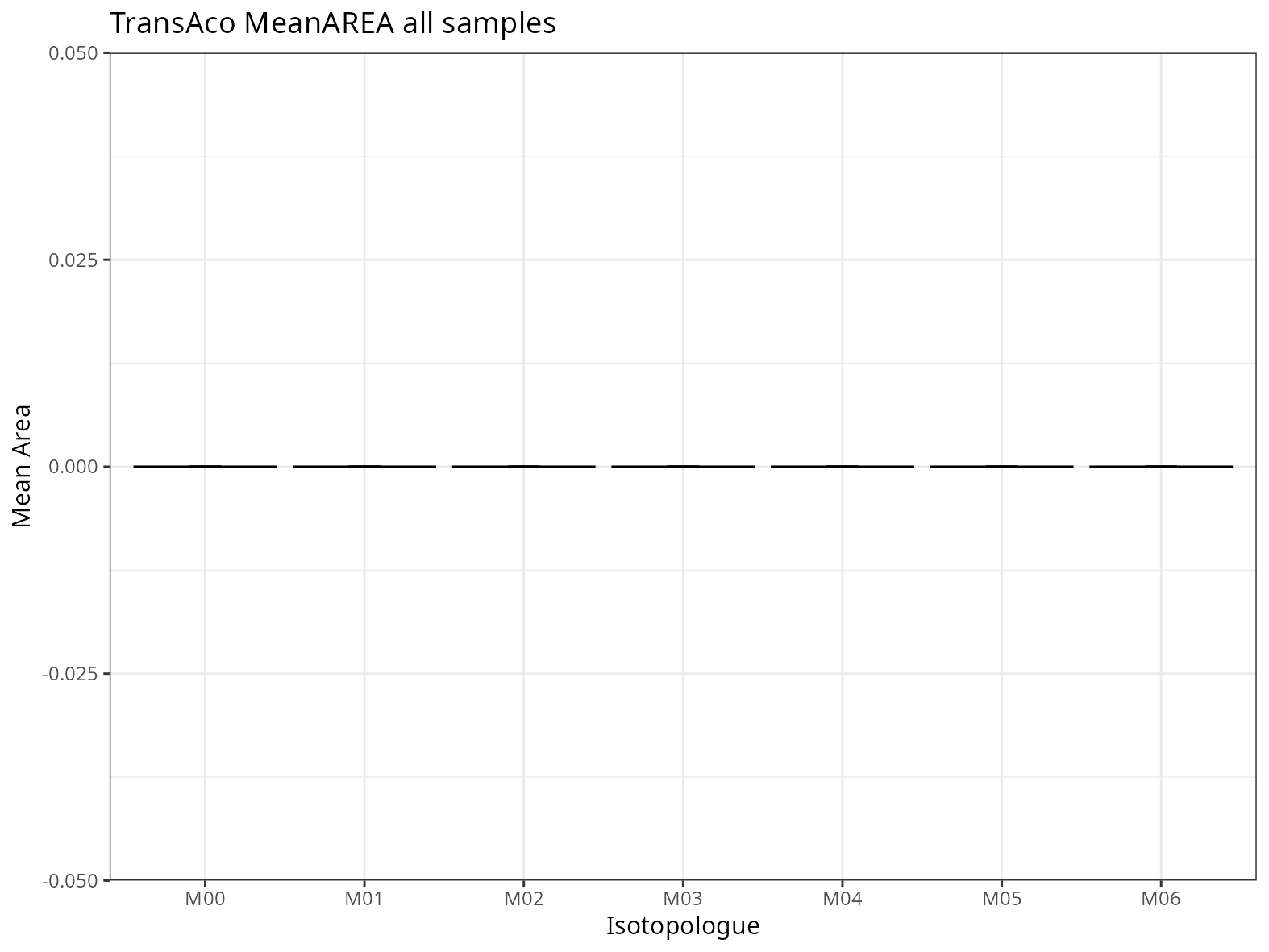

### AREA_SCP_2PG_3PG.png

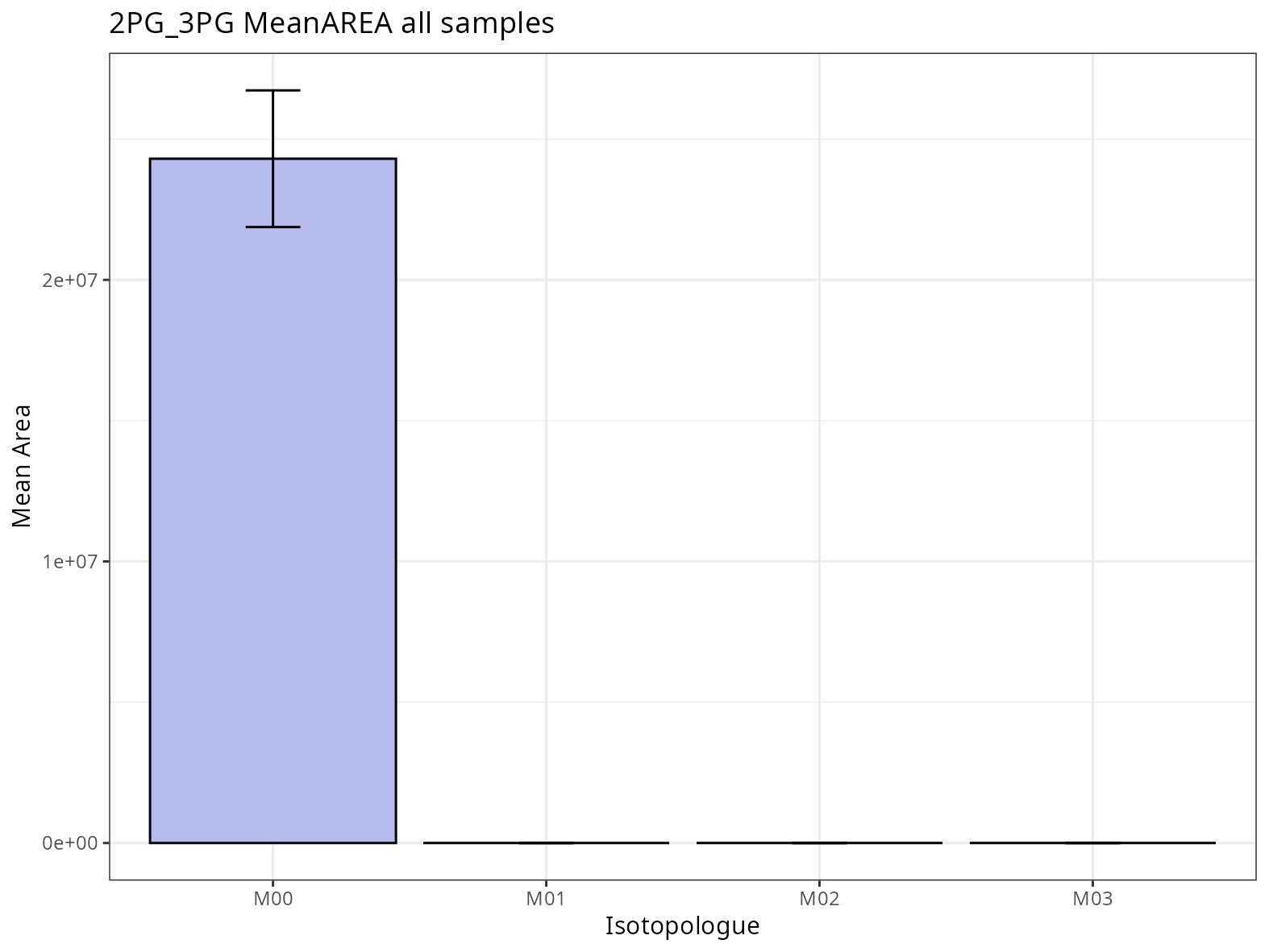

### AREA_SCP_6PG.png

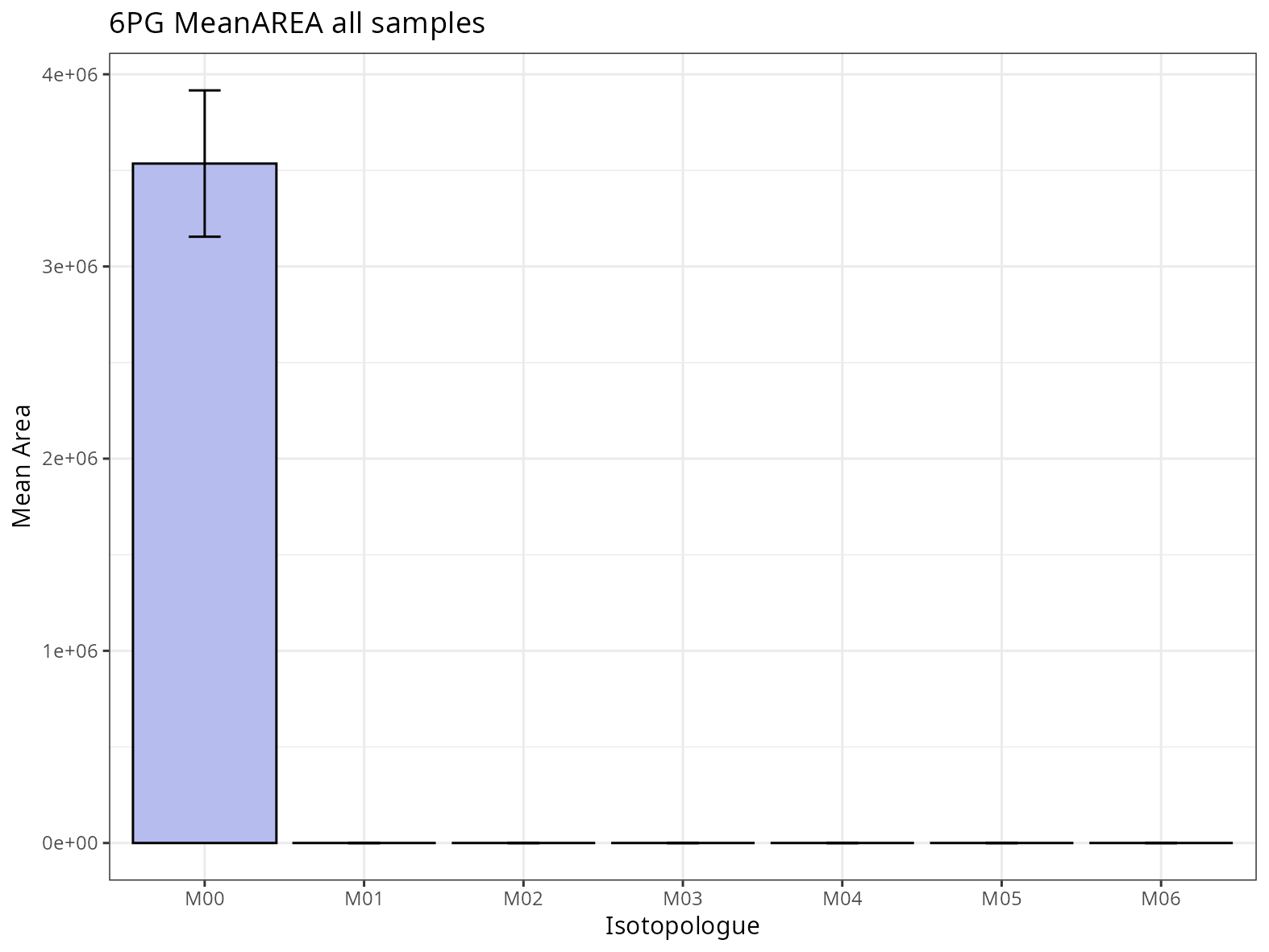

### AREA_SCP_DHAP.png

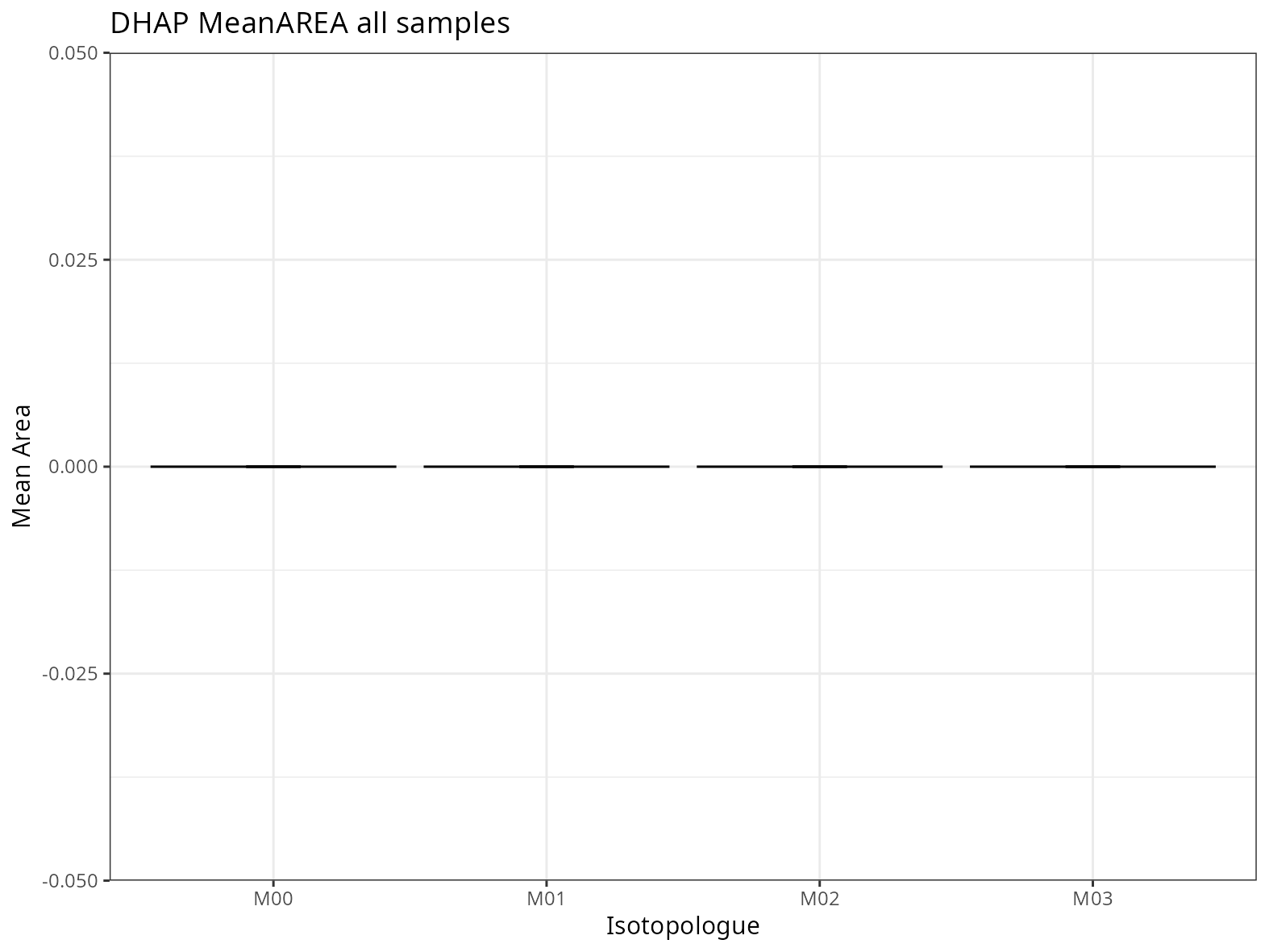

### AREA_SCP_DRib5P.png

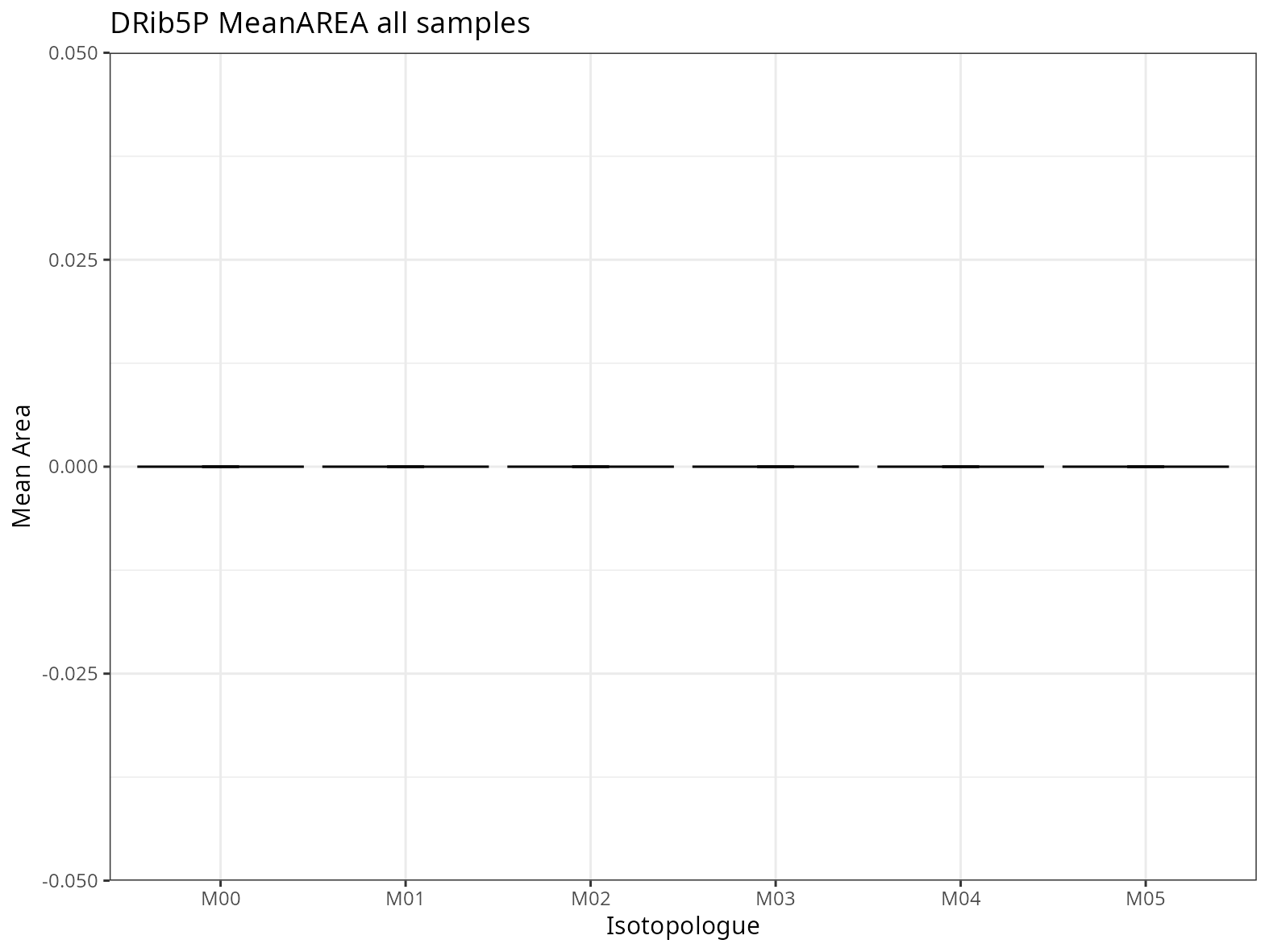

### AREA_SCP_Fru1P.png

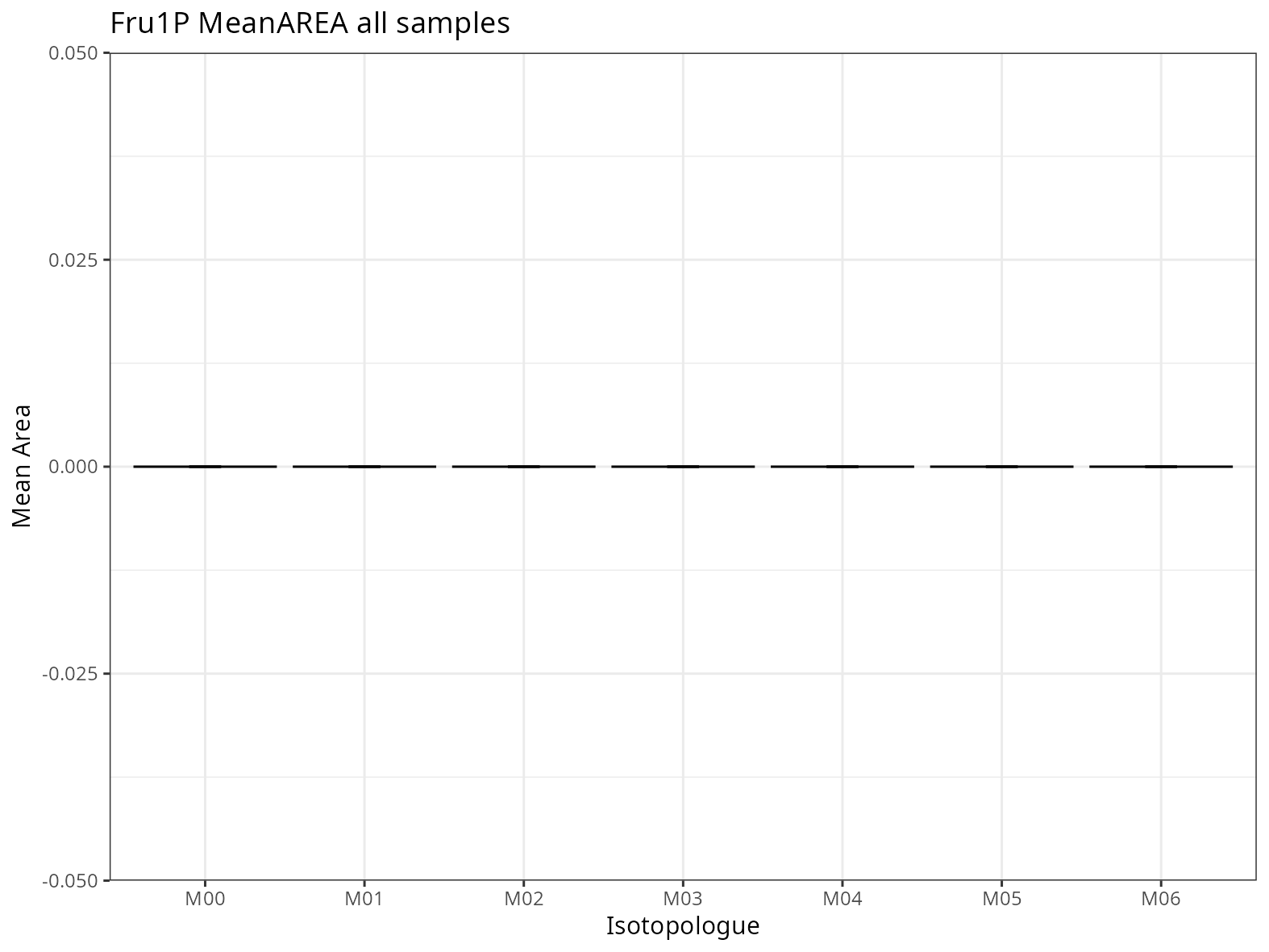

### AREA_SCP_GlcN6P.png

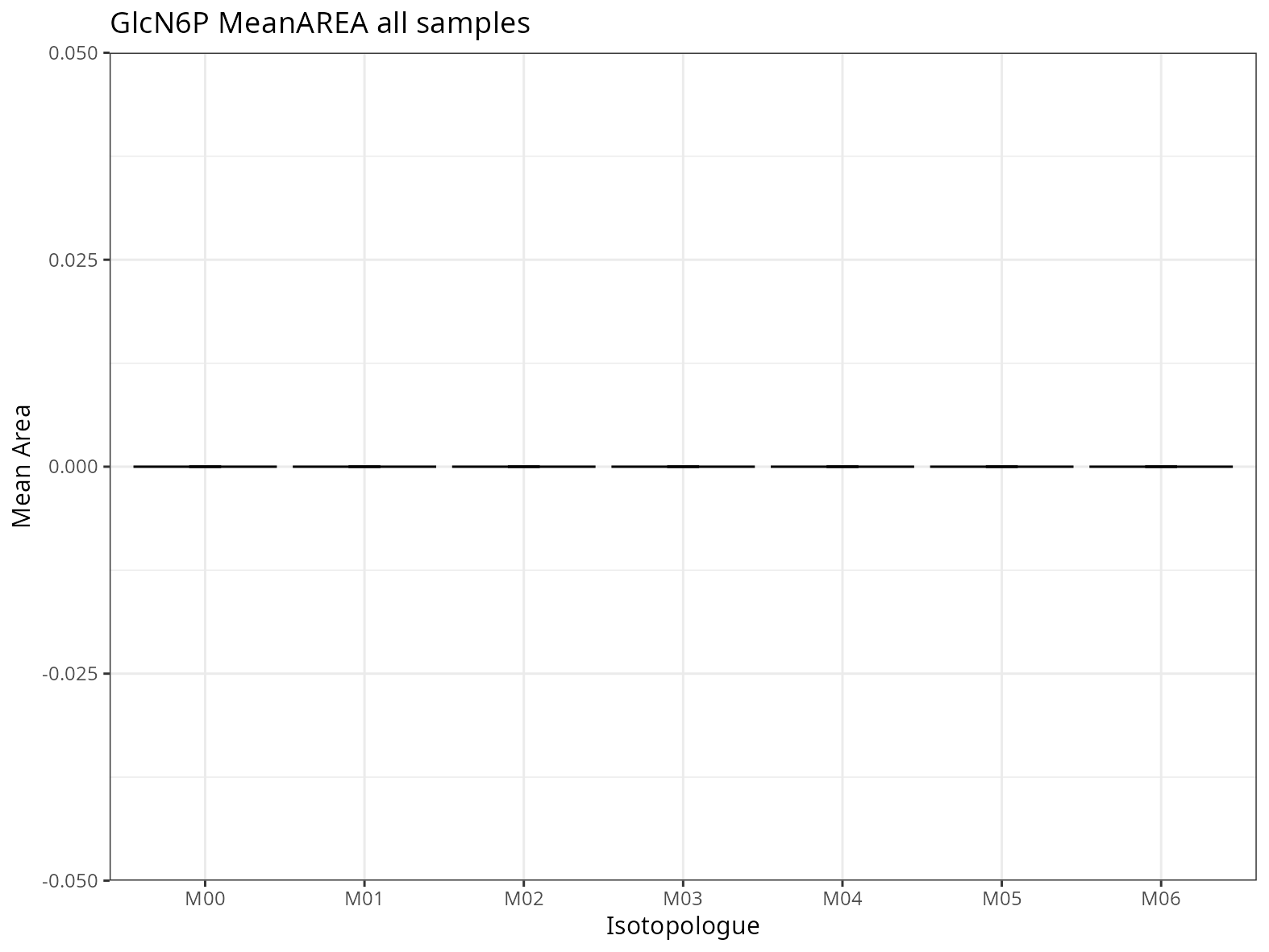

### AREA_SCP_Man6P.png

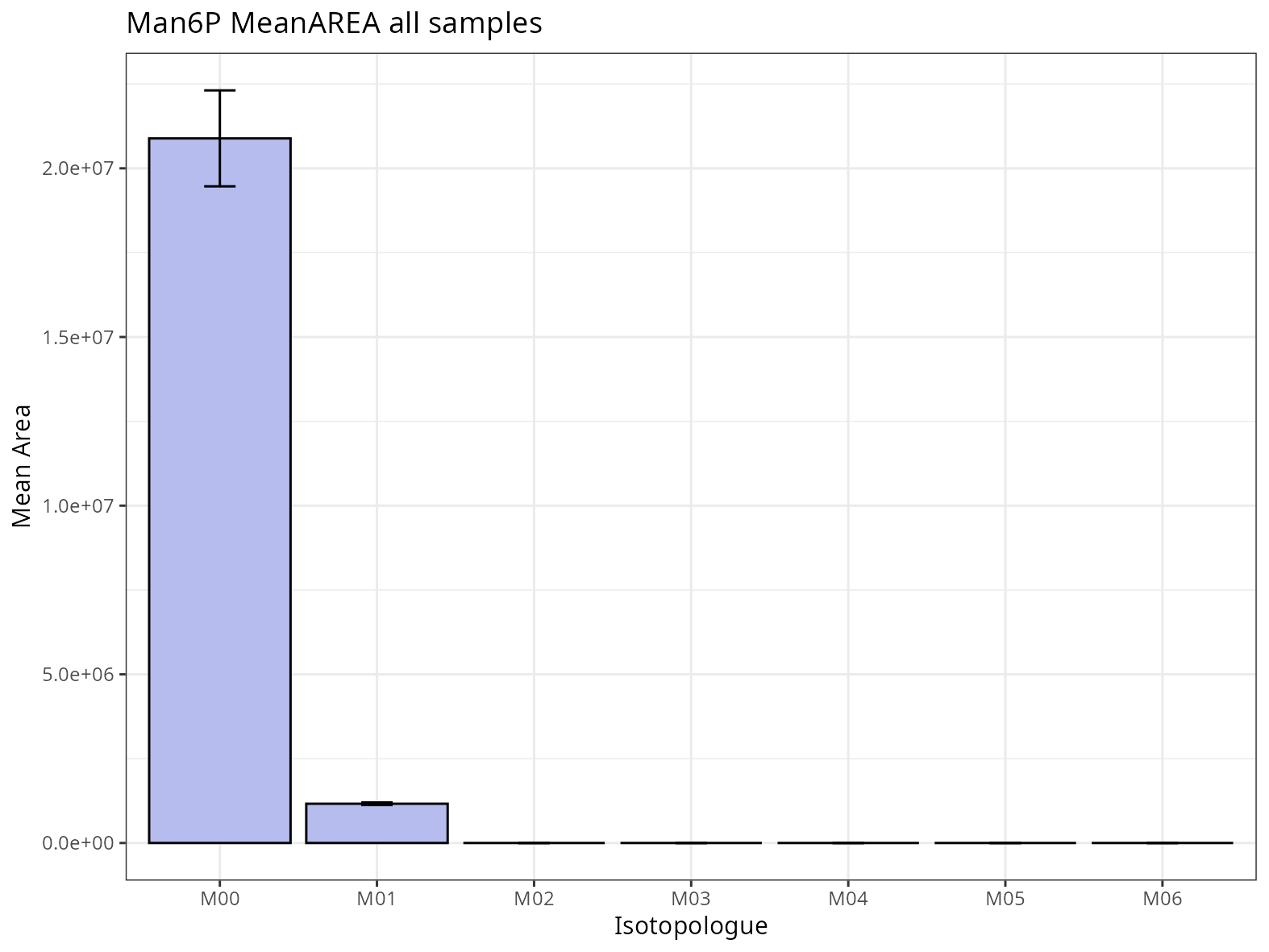

### AREA_SCP_Pent5P.png

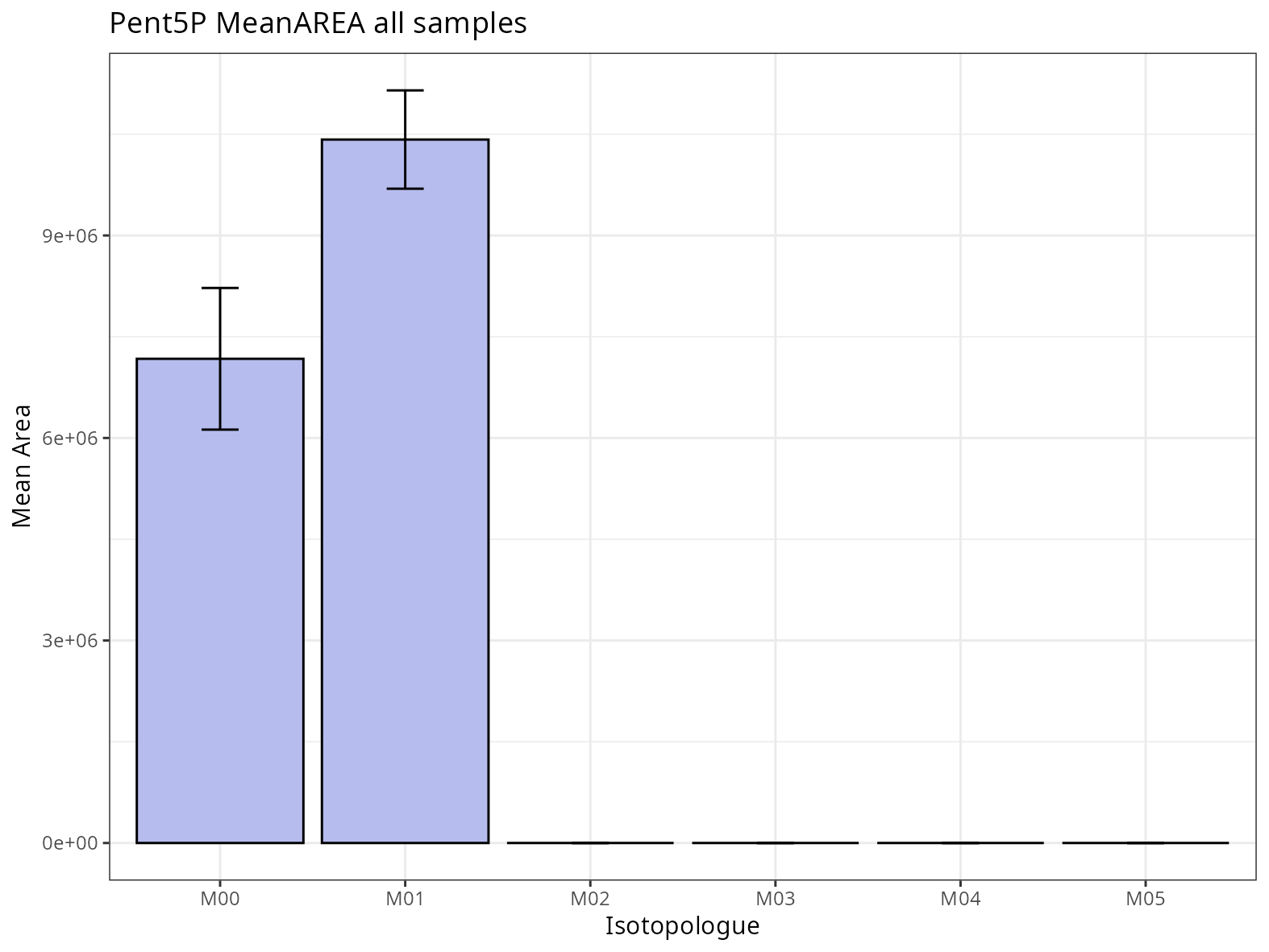

### AREA_SCP_PEP.png

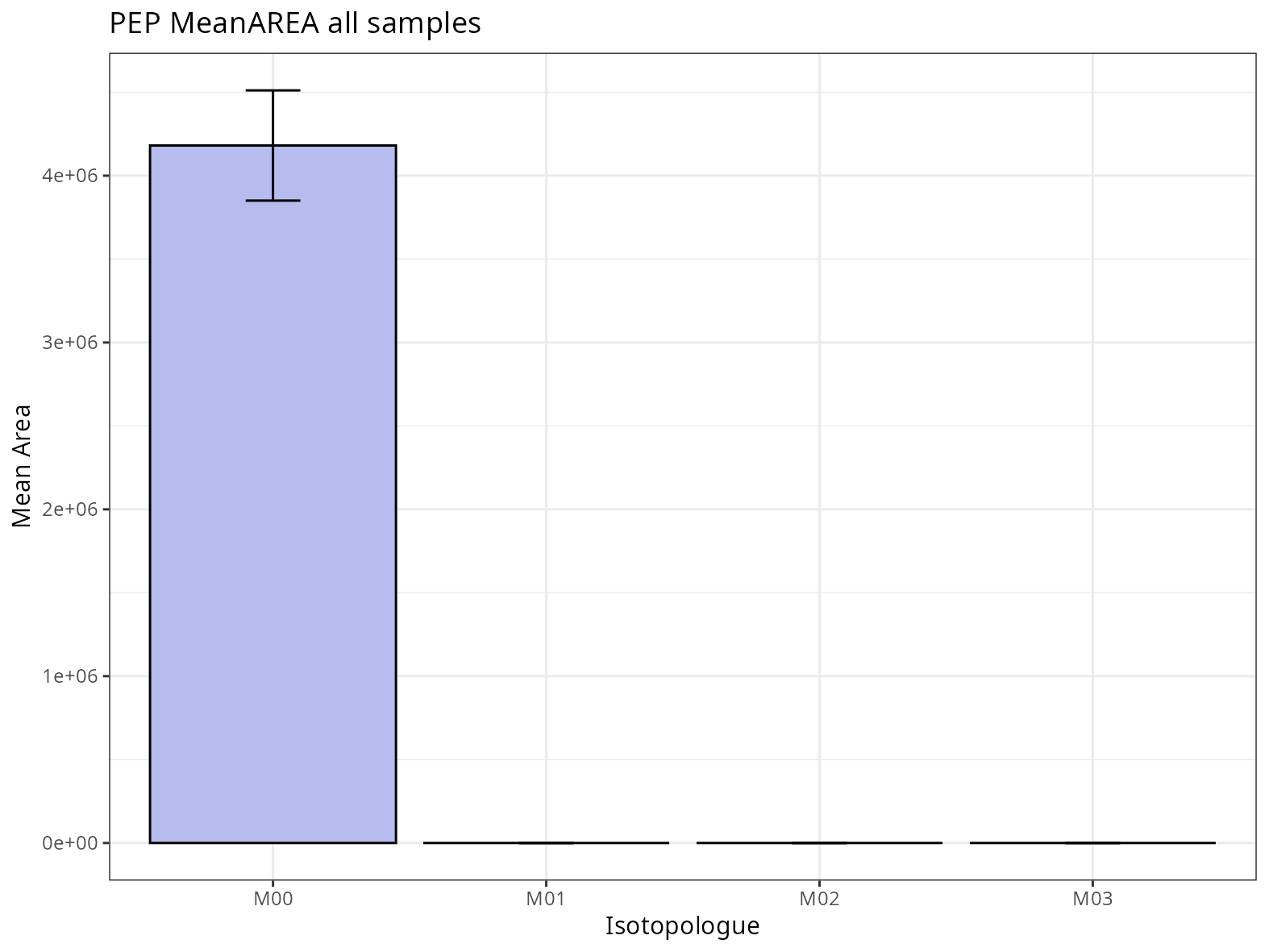

### AREA_SCP_PRPP.png

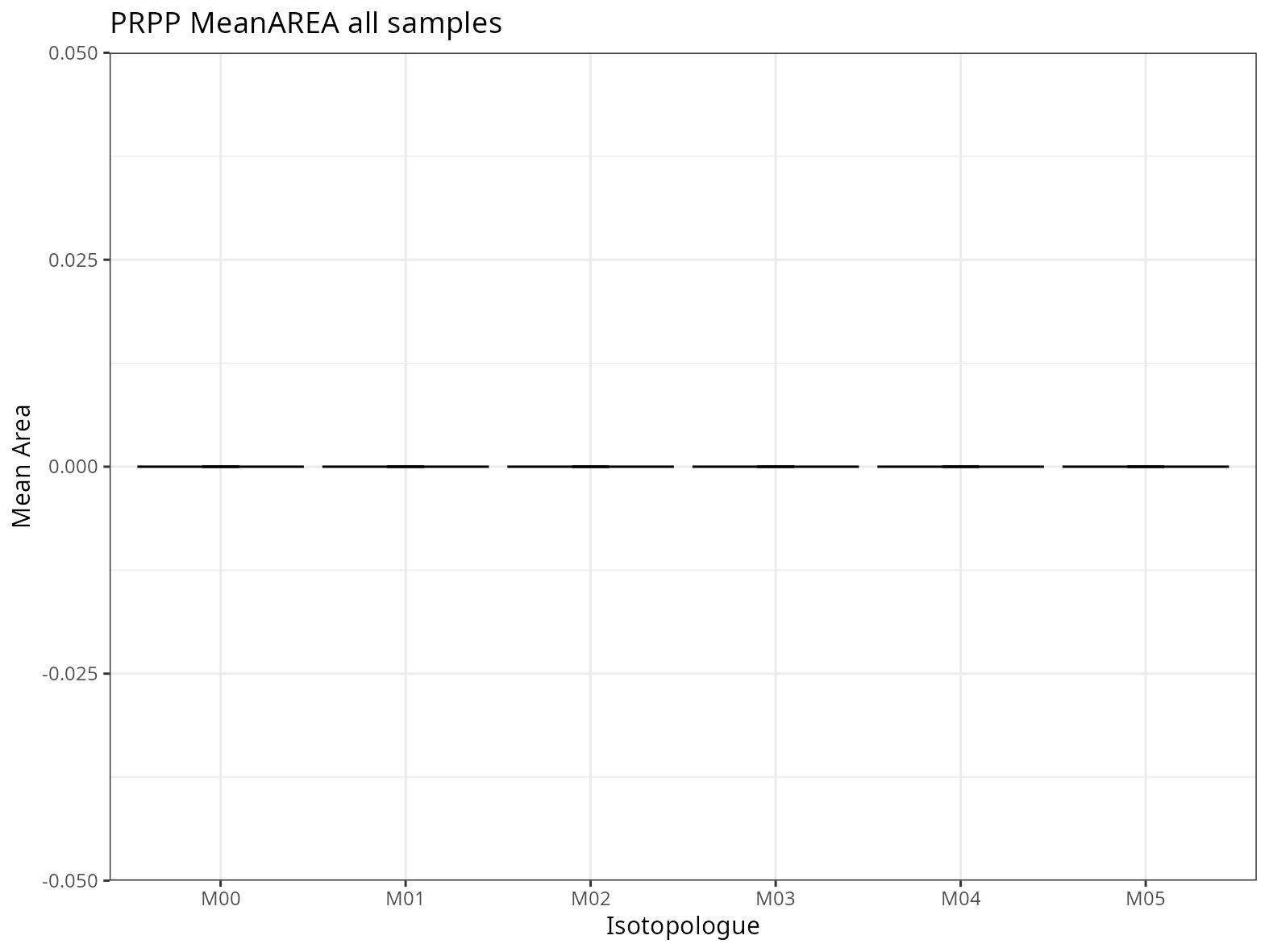

### AREA_SCP_Shi3P.png

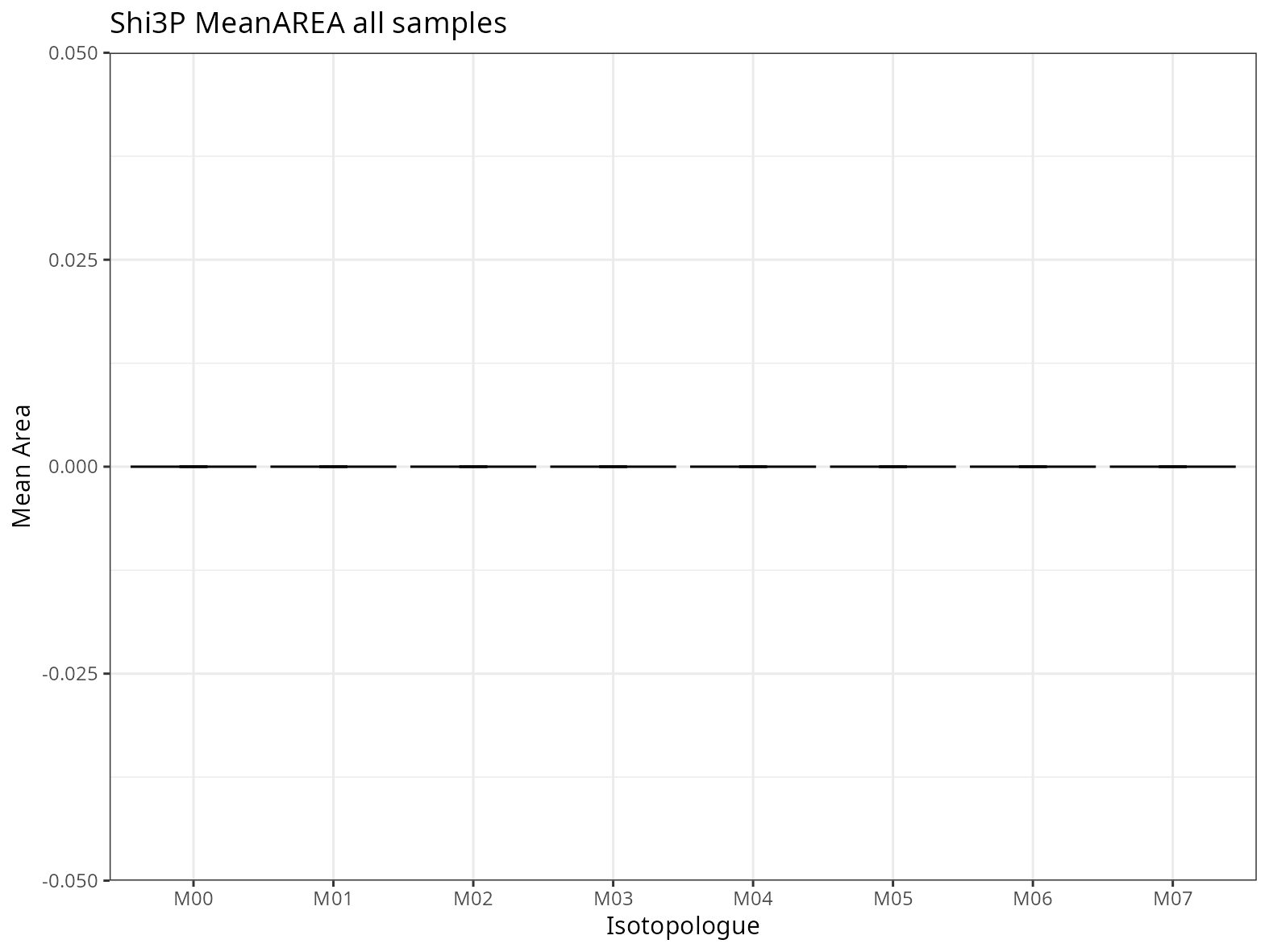

### AREA_SN_ADPGlc.png

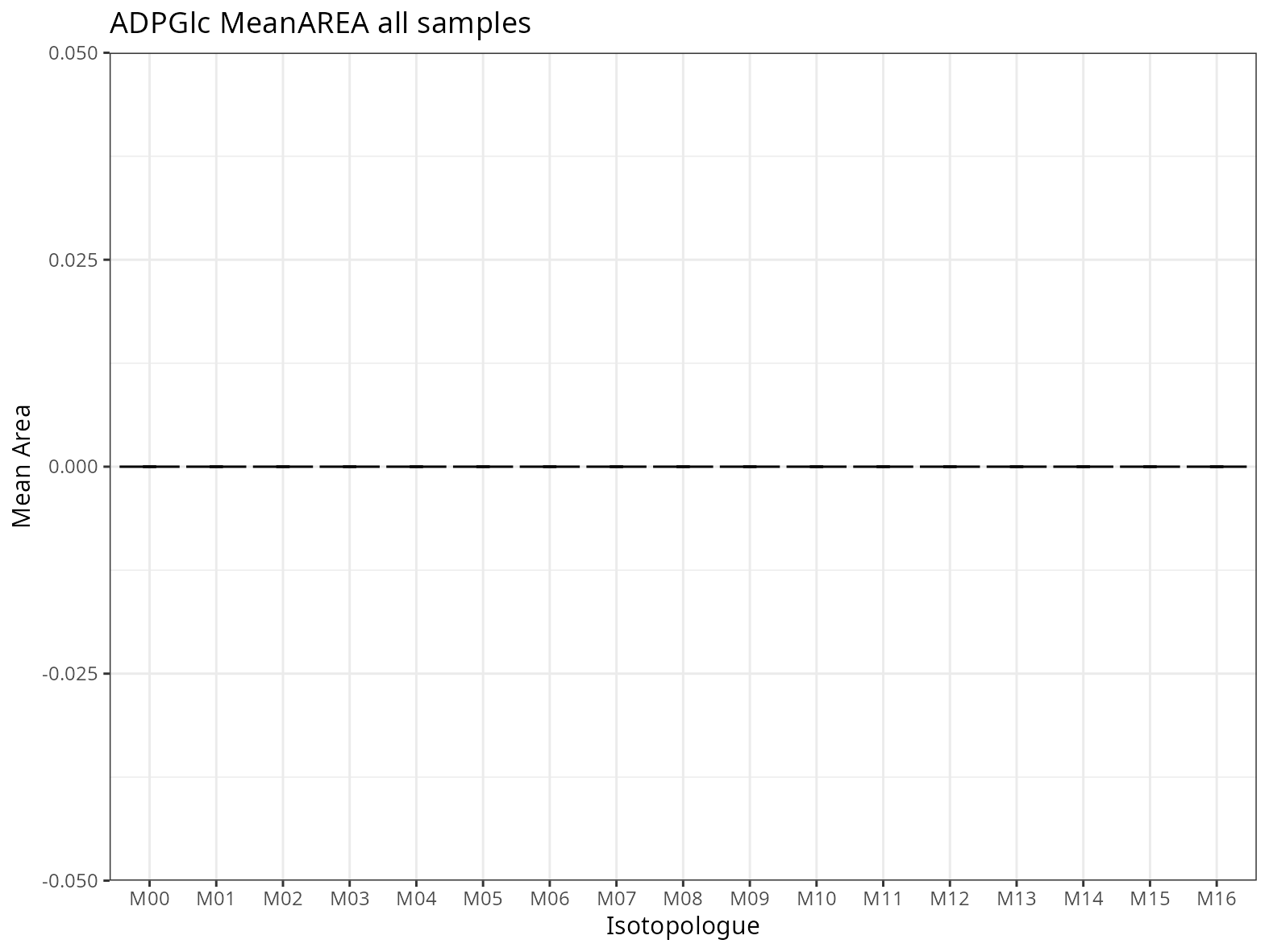

### AREA_SN_AMP.png

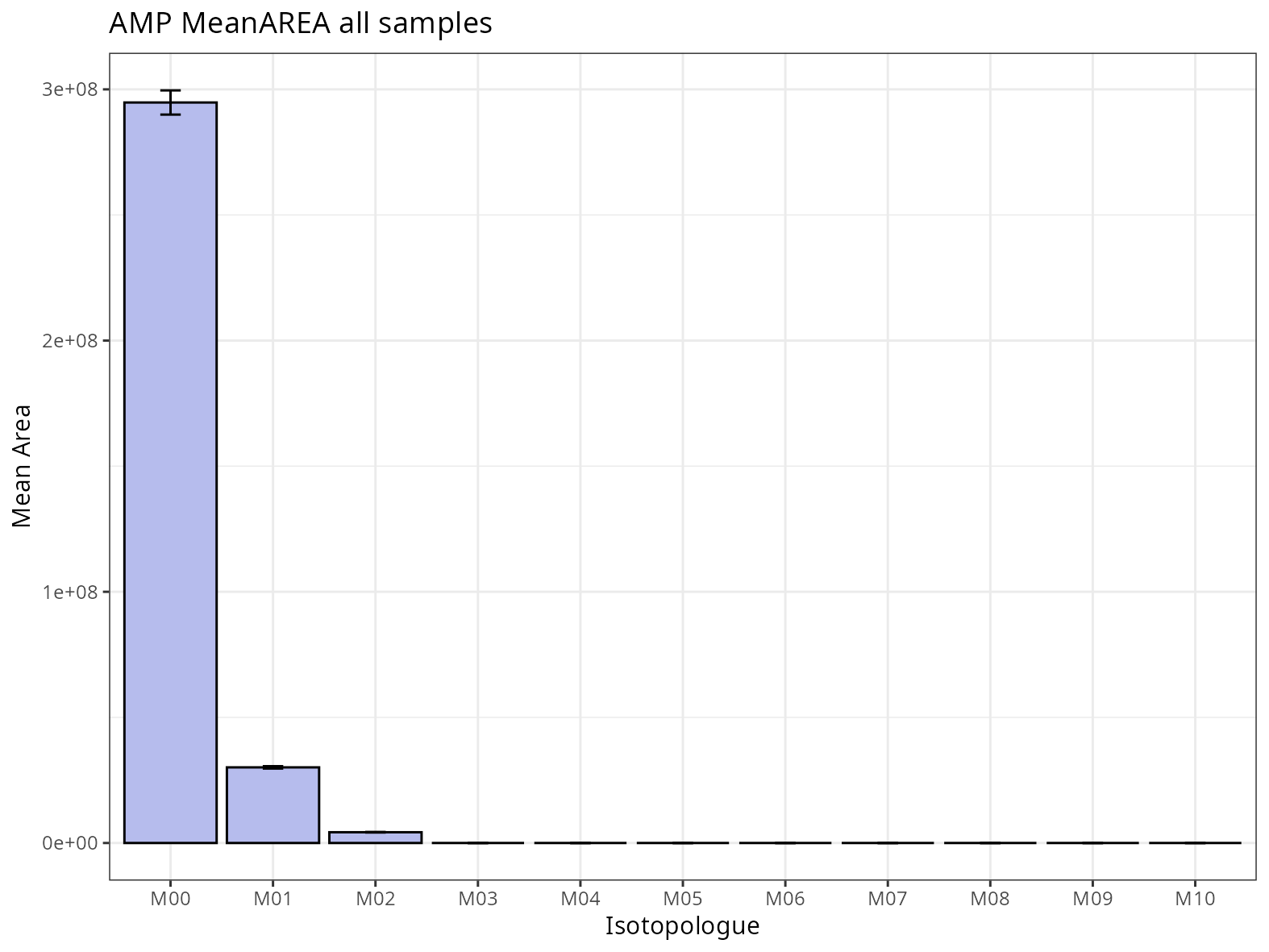

### AREA_SN_ATP.png

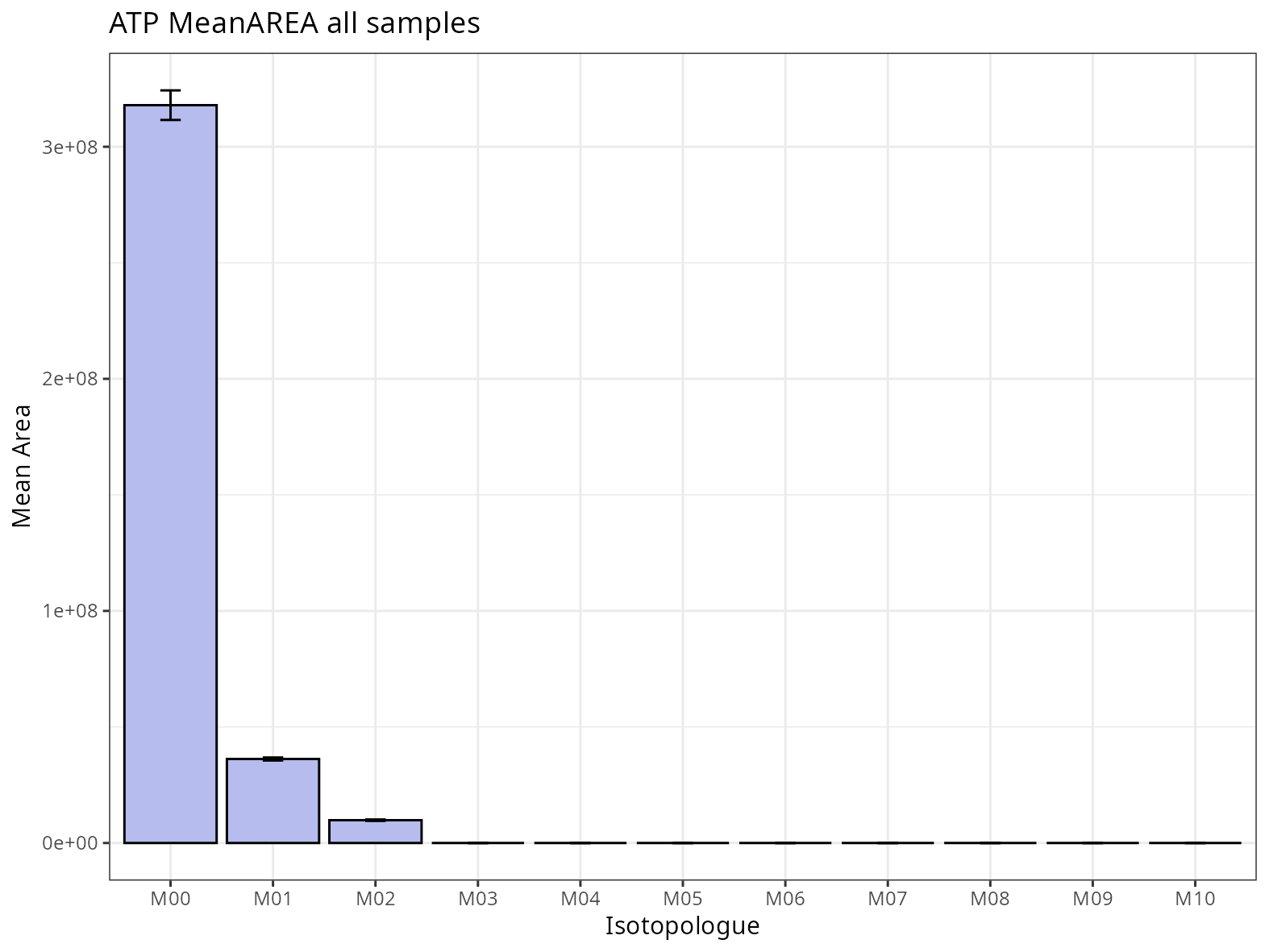

### AREA_SN_cGMP.png

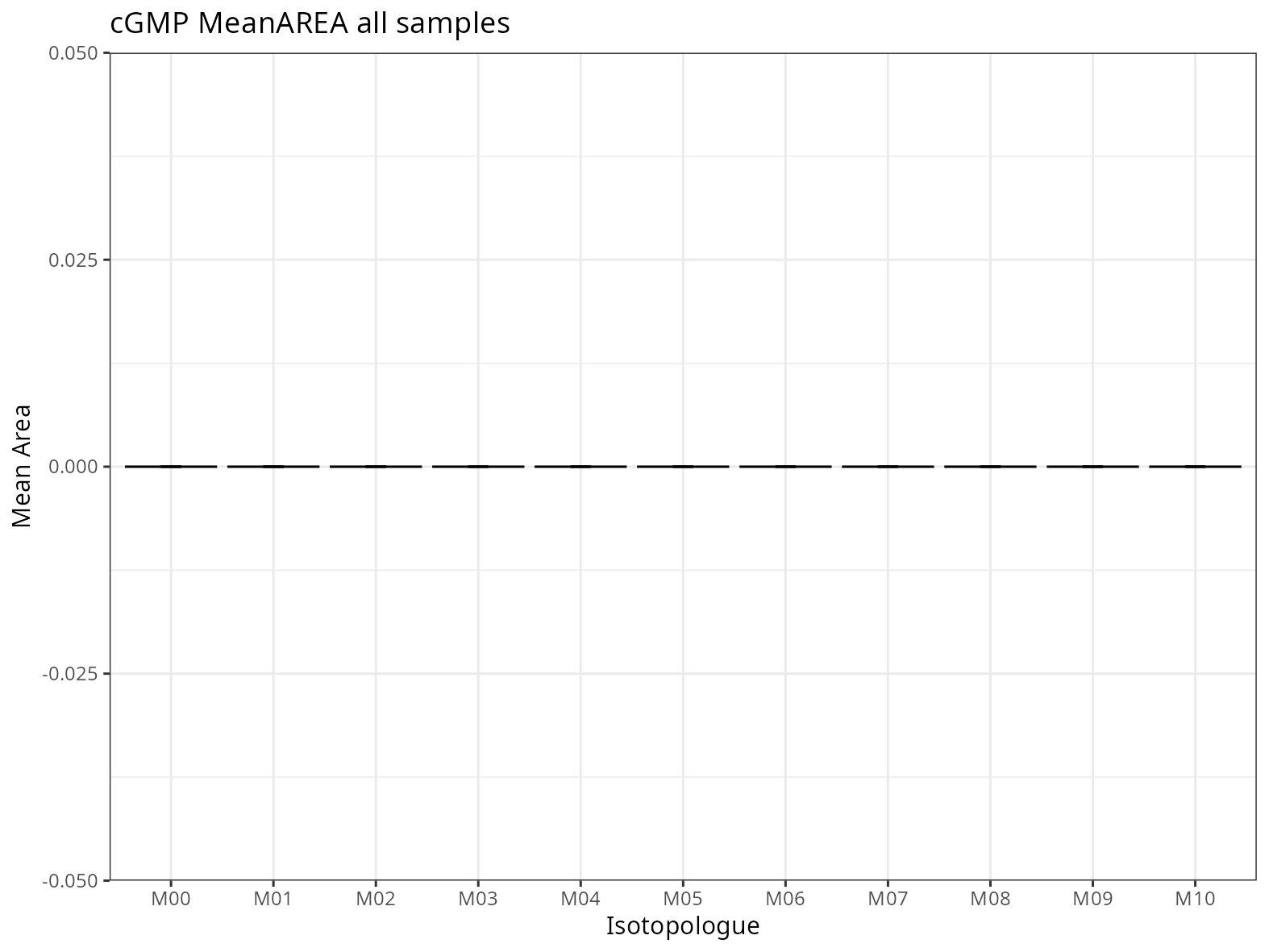

### AREA_SN_CMP.png

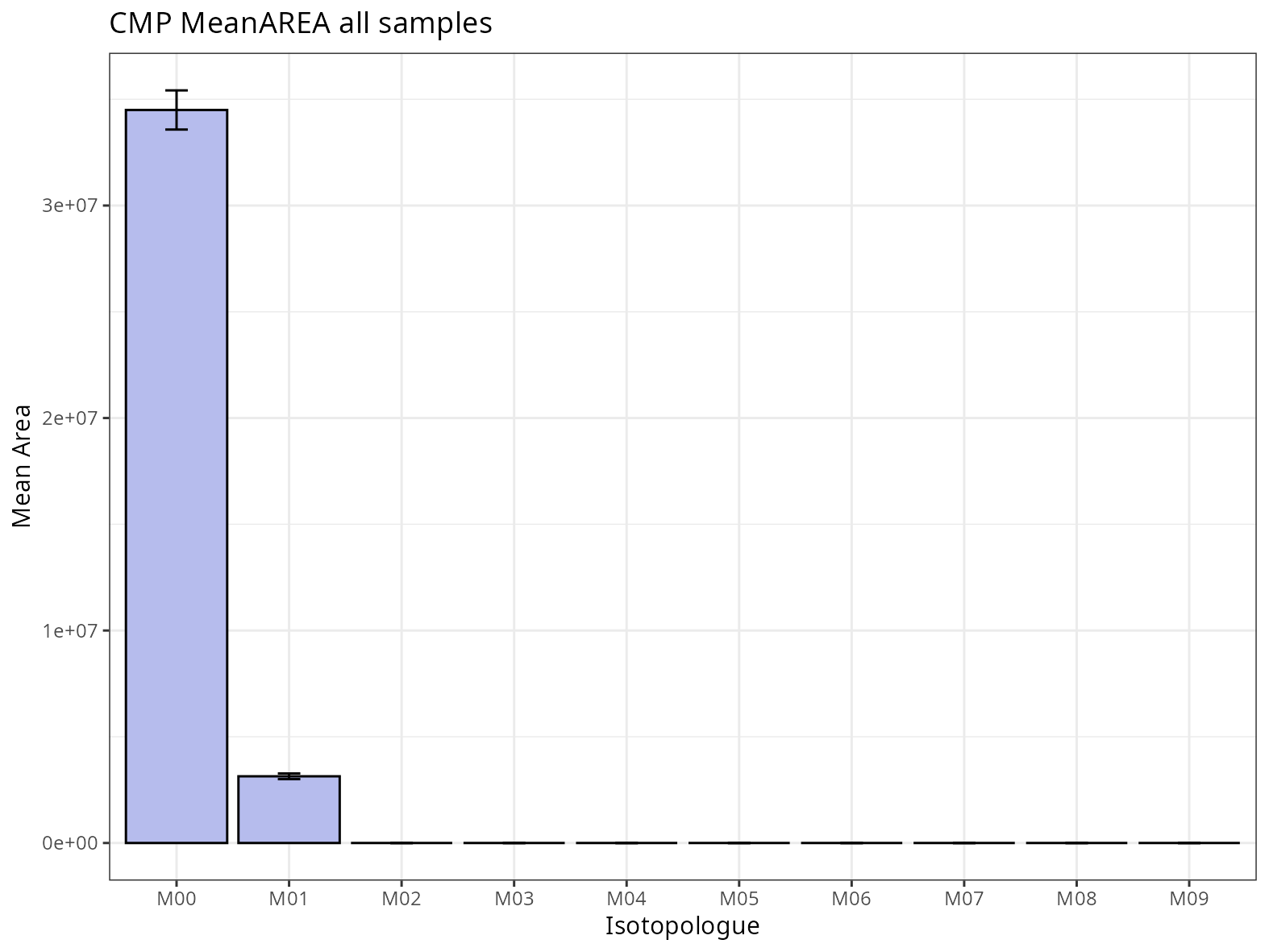

### AREA_SN_CTP.png

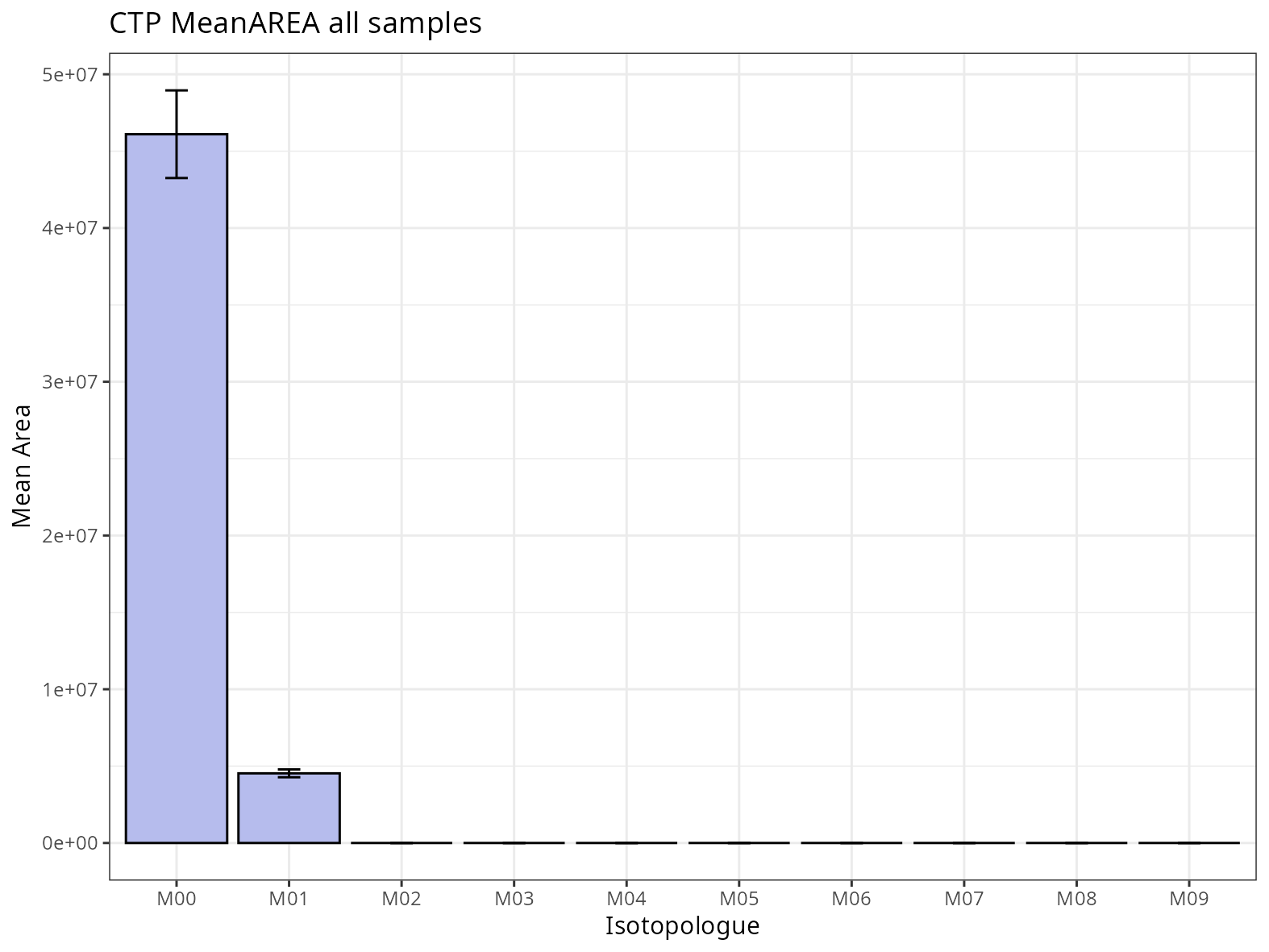

### AREA_SN_dADP.png

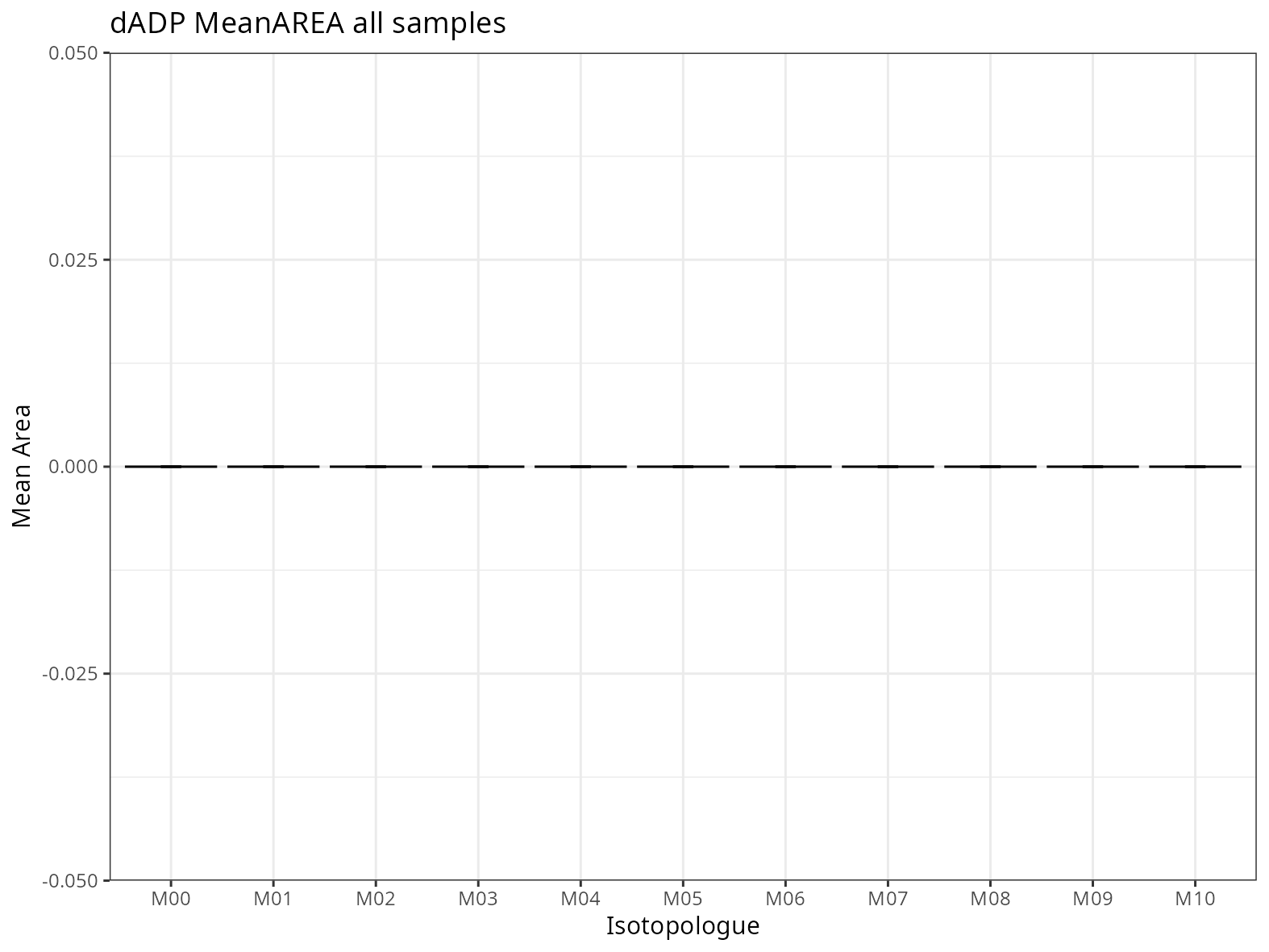

### AREA_SN_GTP.png

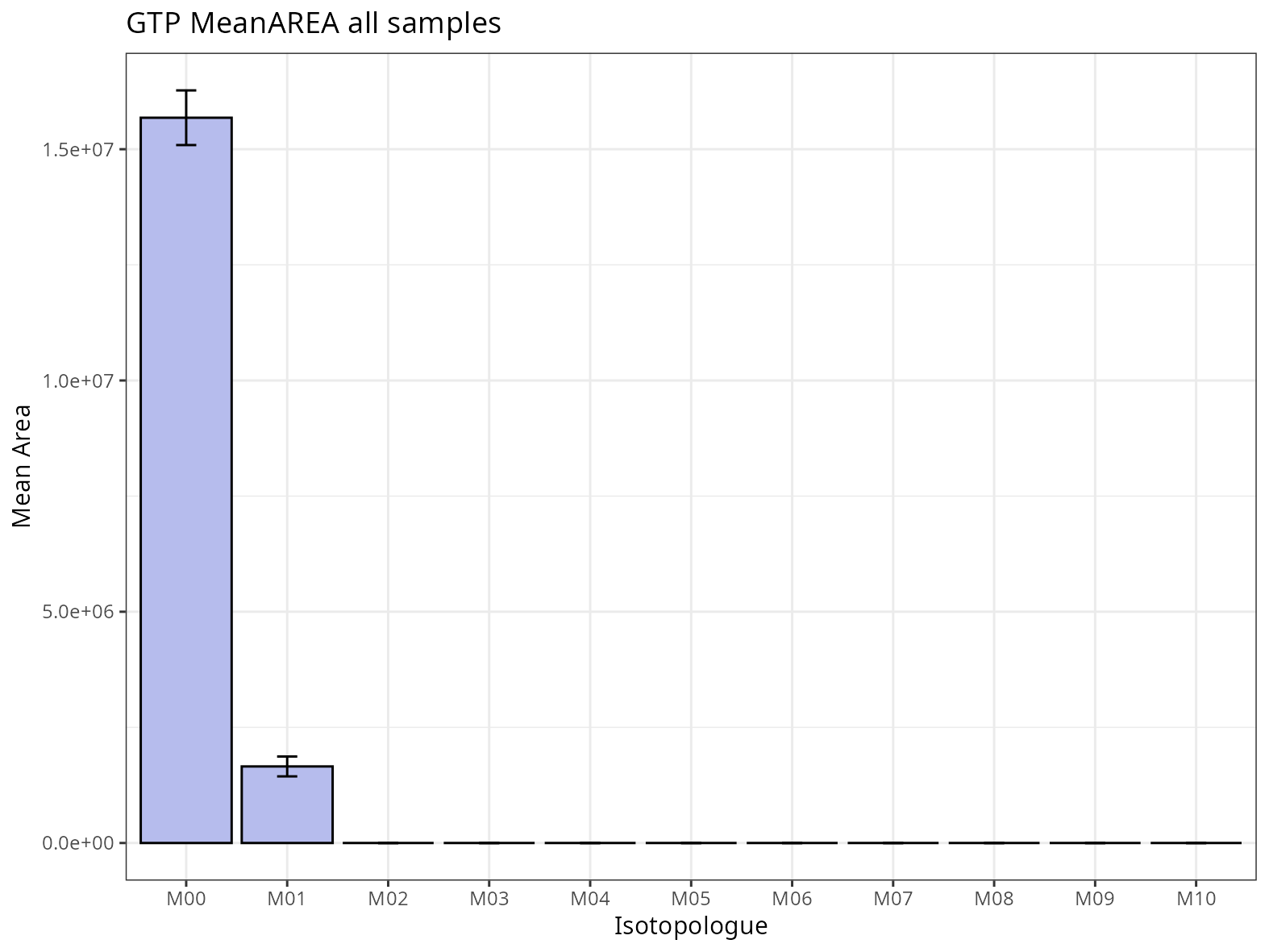

### AREA_SN_UDP.png

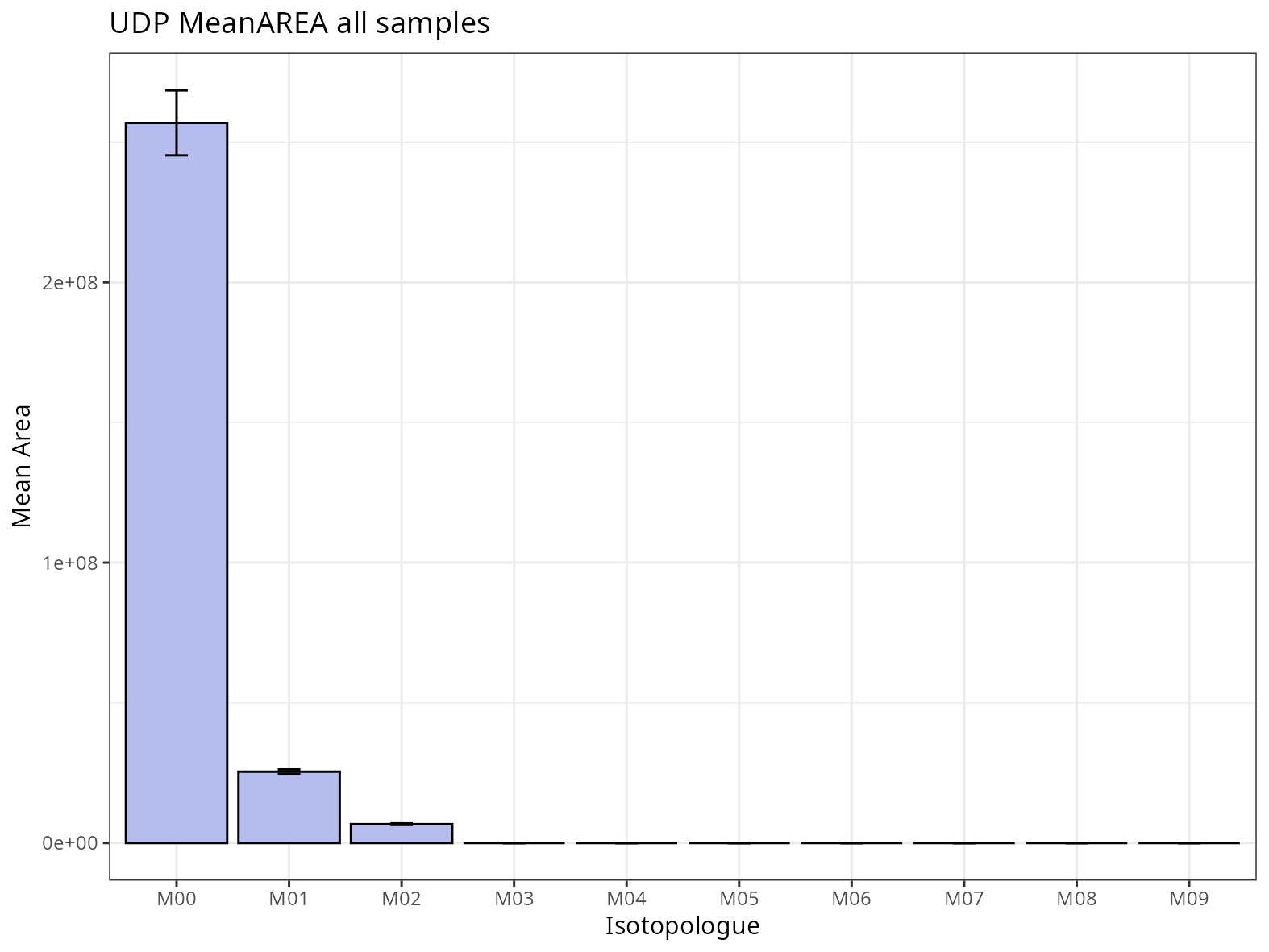

### AREA_SN_UDPGlc.png

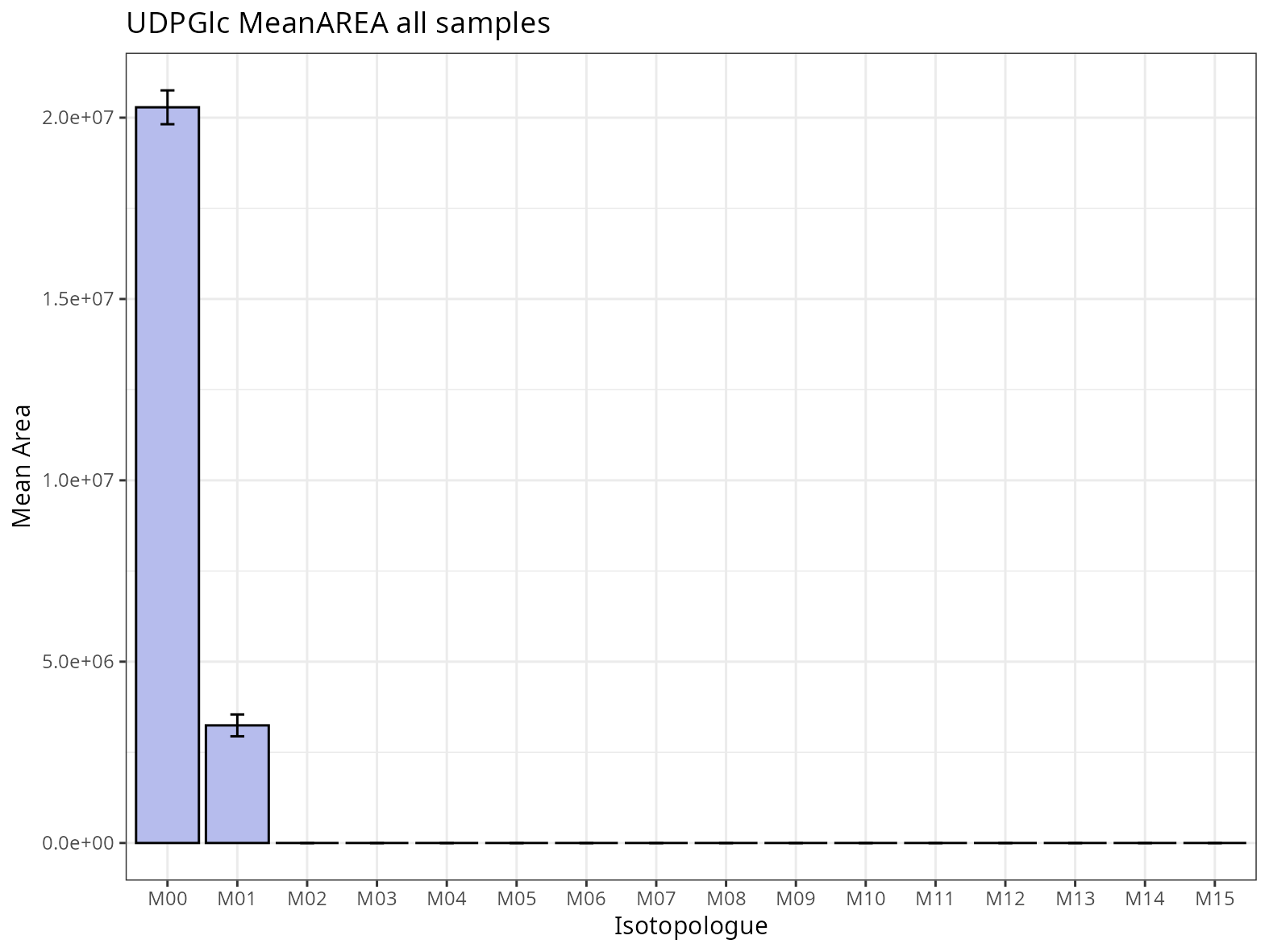

### AREA_SN_UMP.png

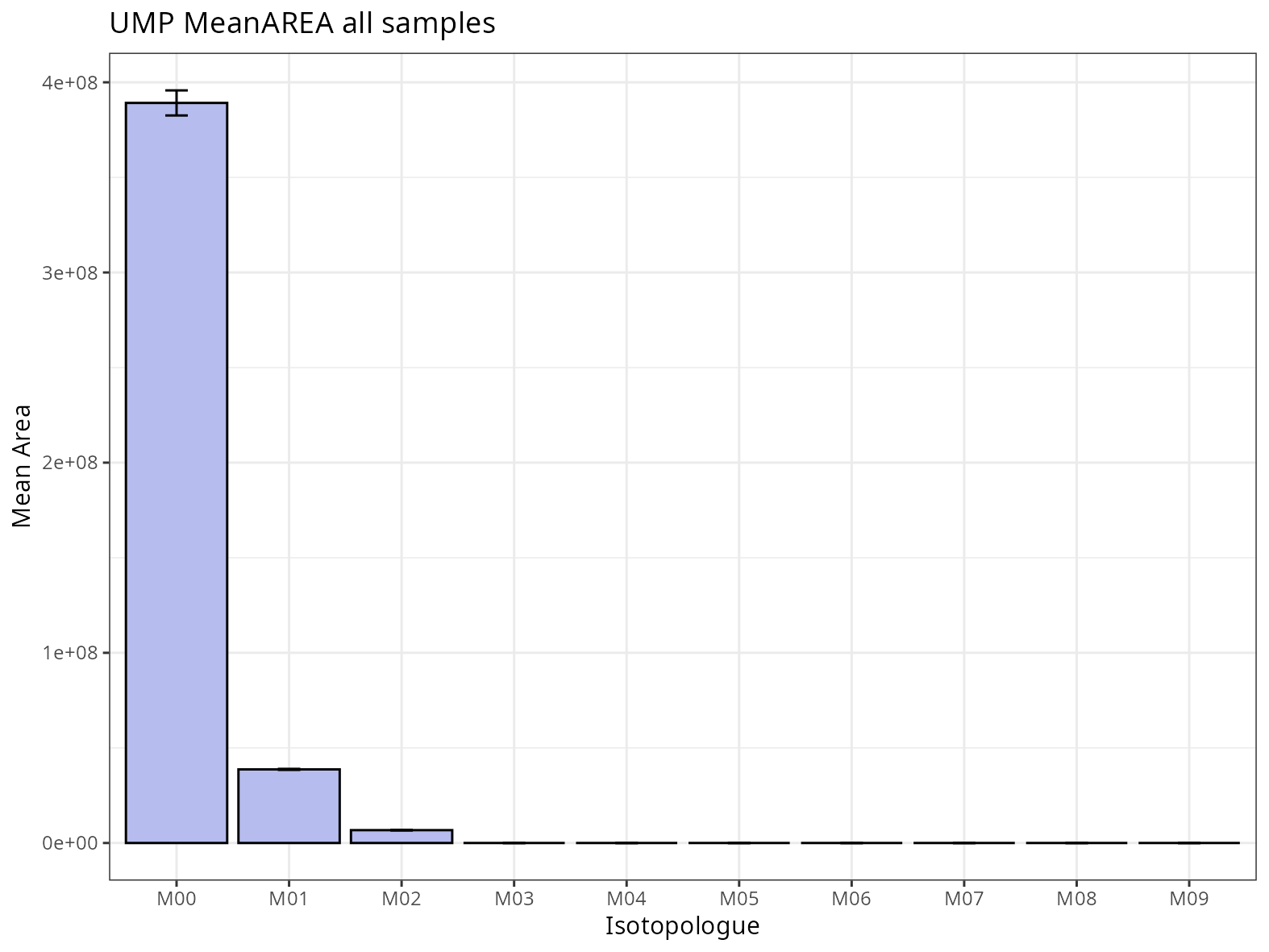

### AREA_SN_Uracil.png

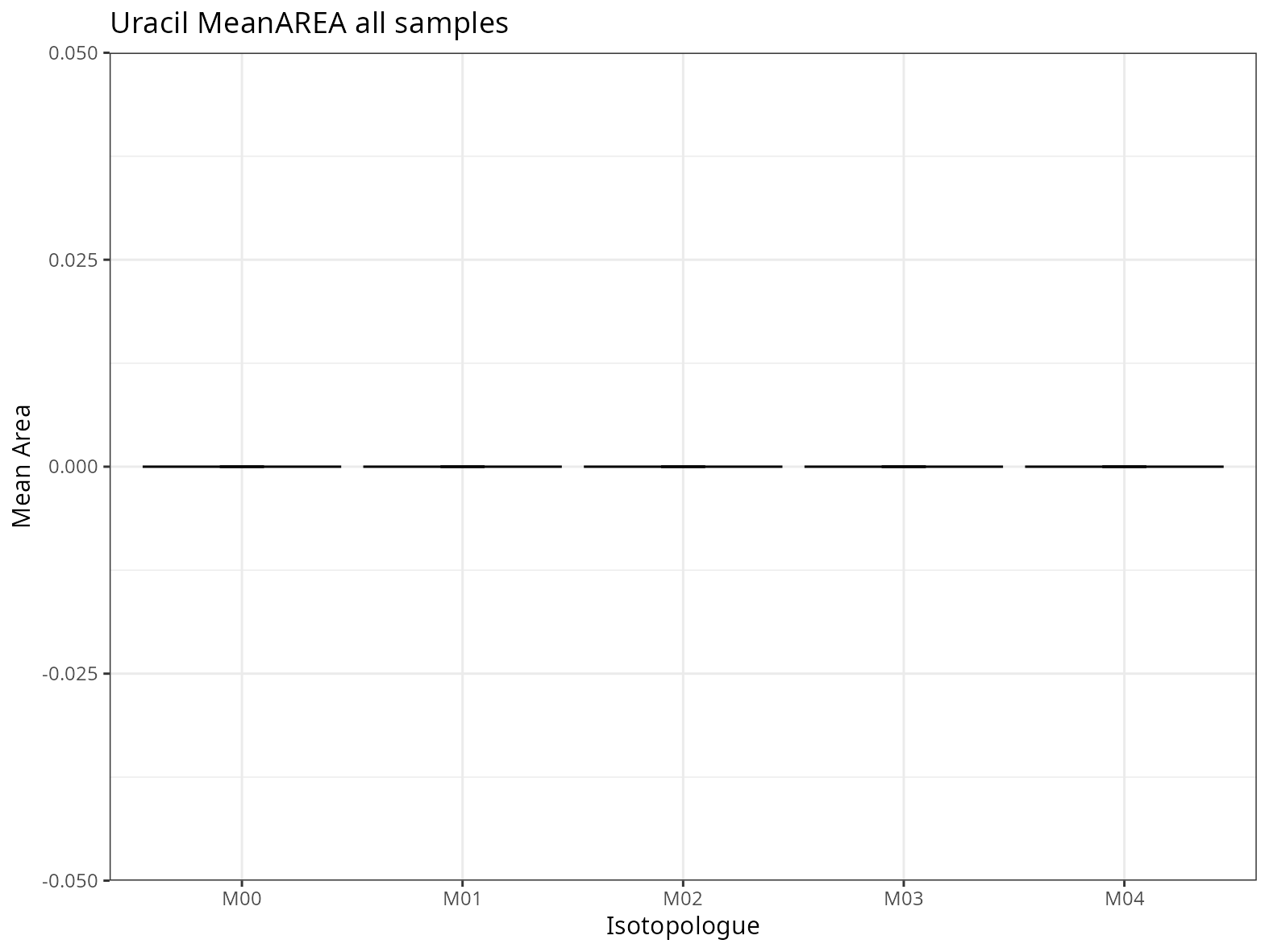

### AREA_SN_Uridine.png

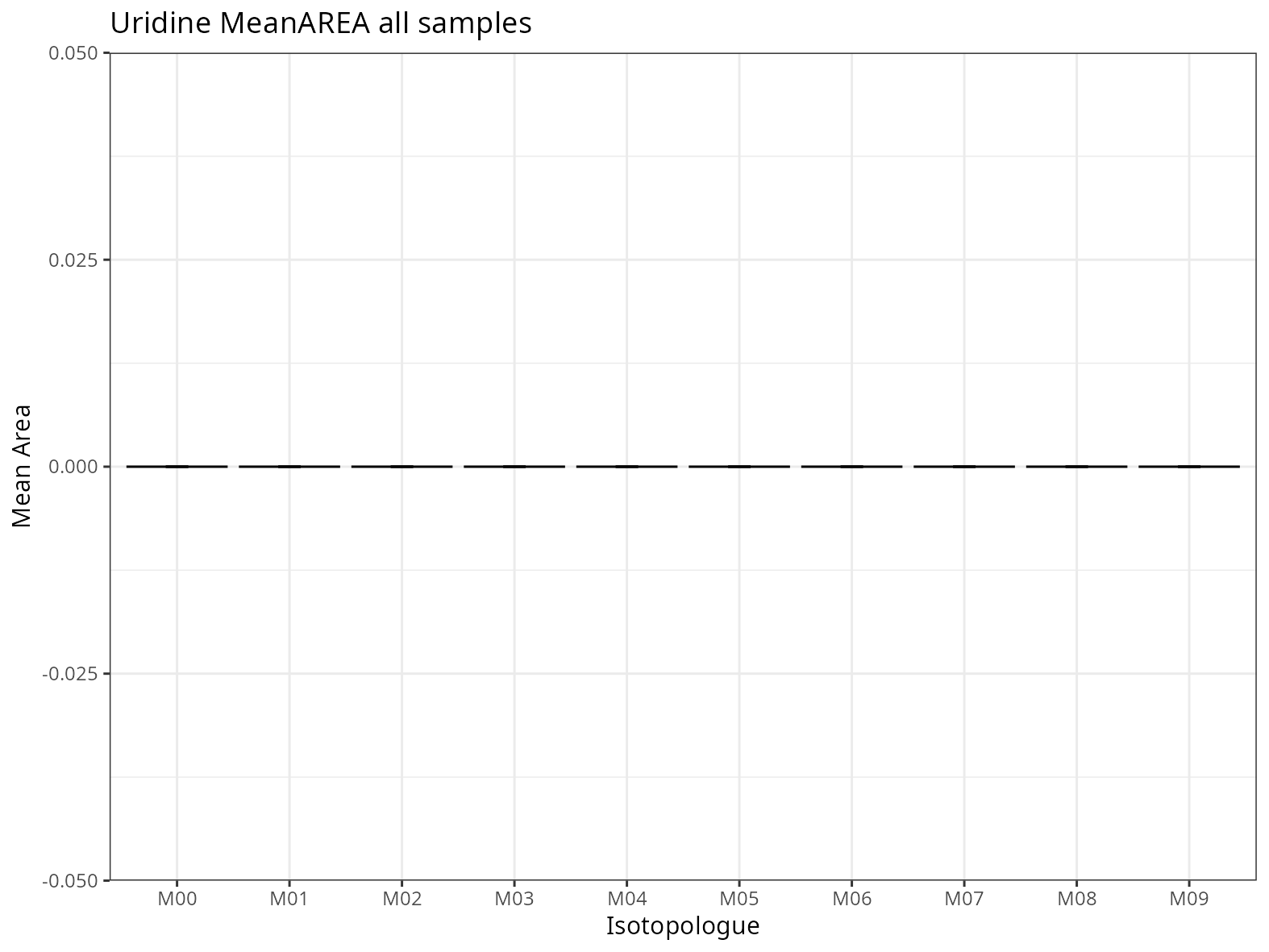

### barplot_EnrC13.png

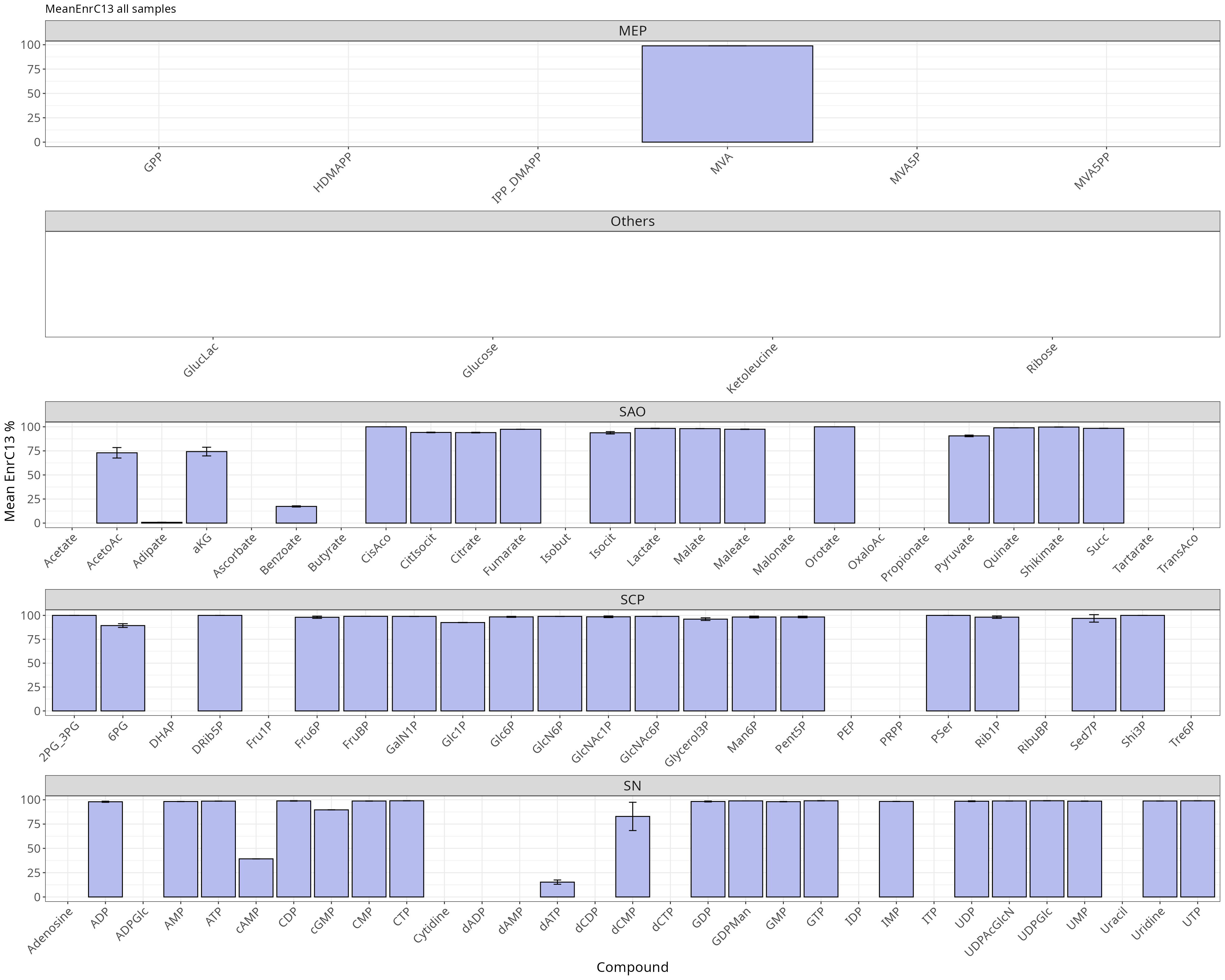

### CID_MEP_MVA.png

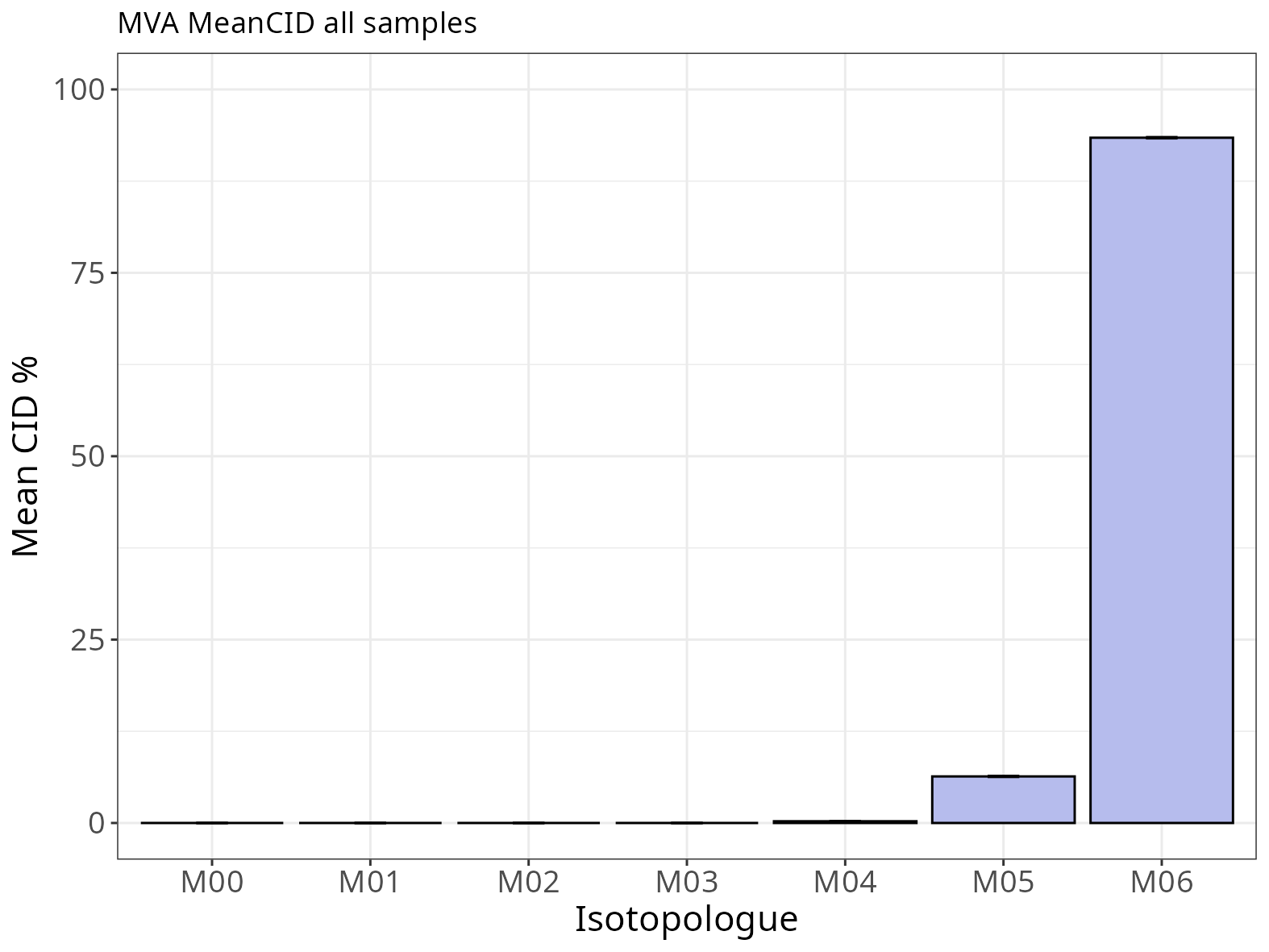

### CID_Others_Ketoleucine.png

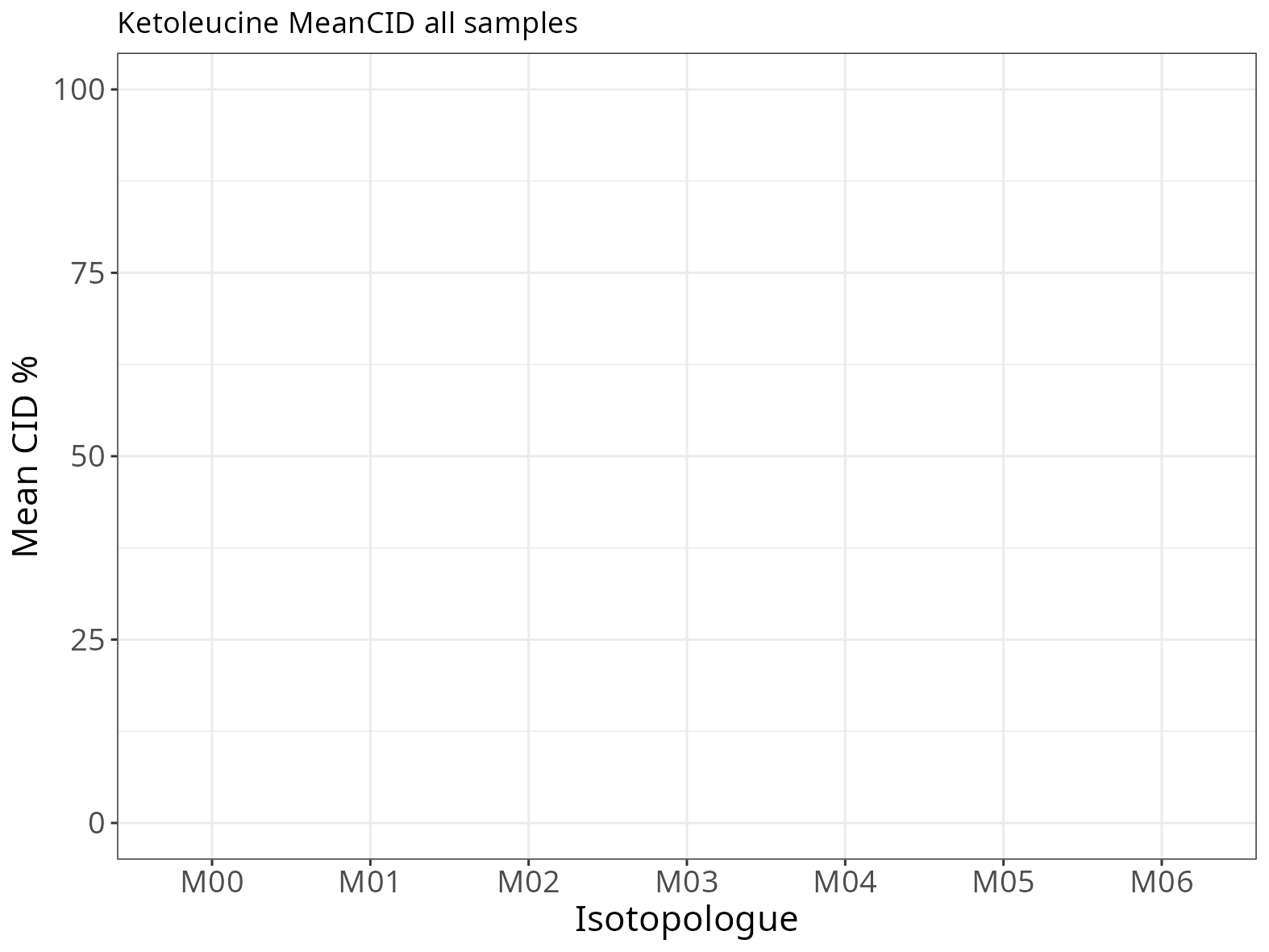

### CID_SAO_AcetoAc.png

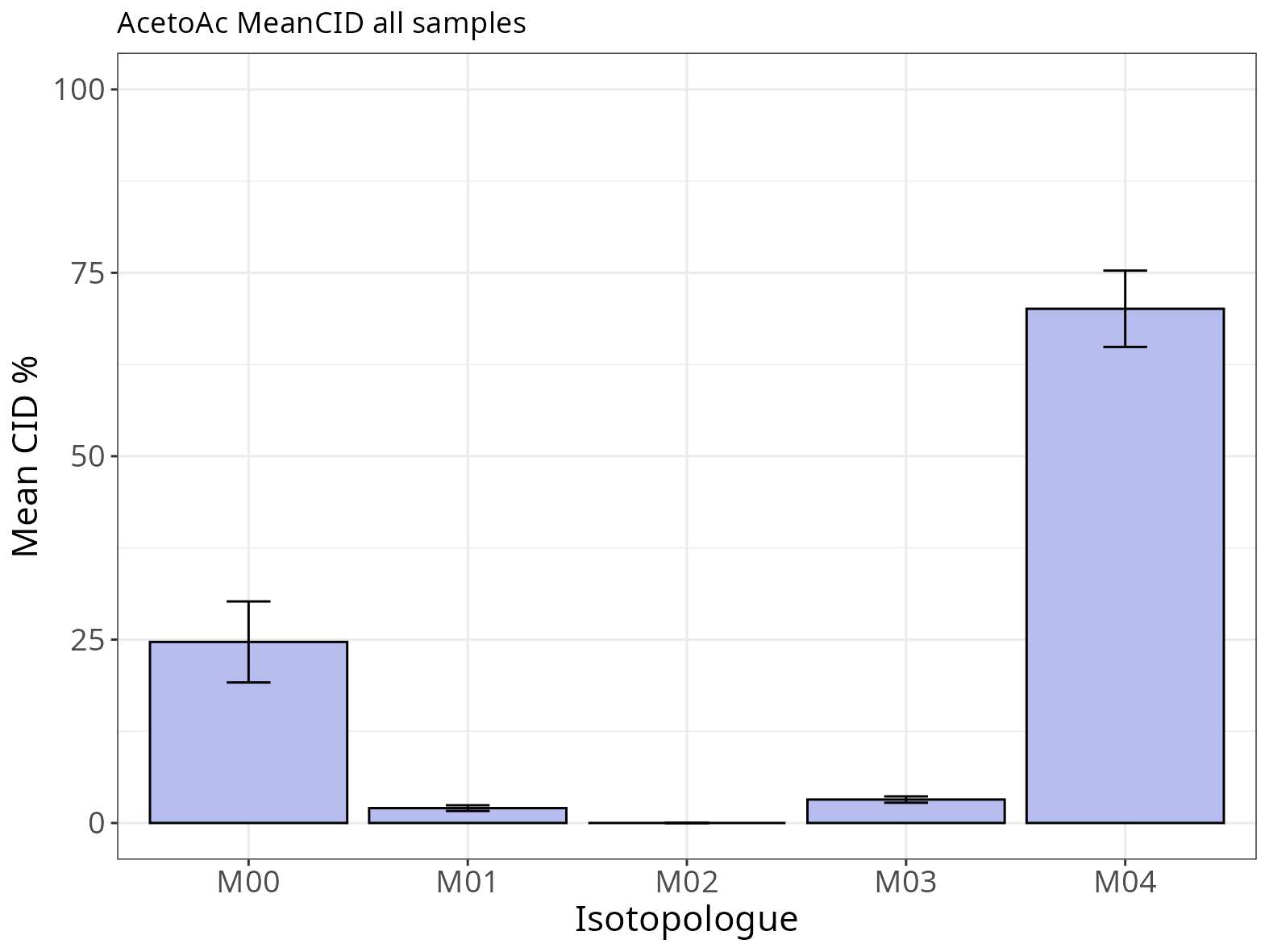

### CID_SAO_Adipate.png

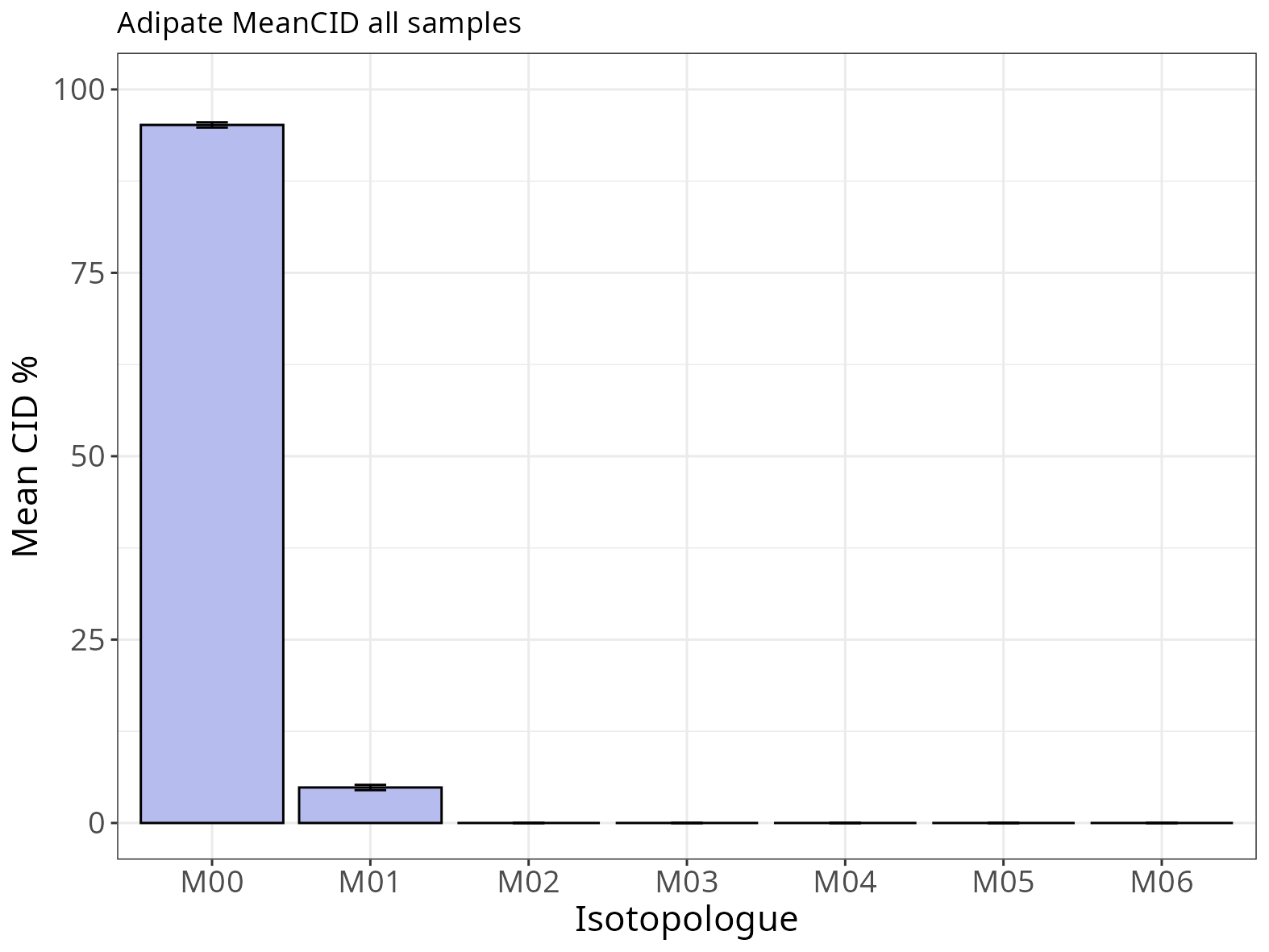

### CID_SAO_aKG.png

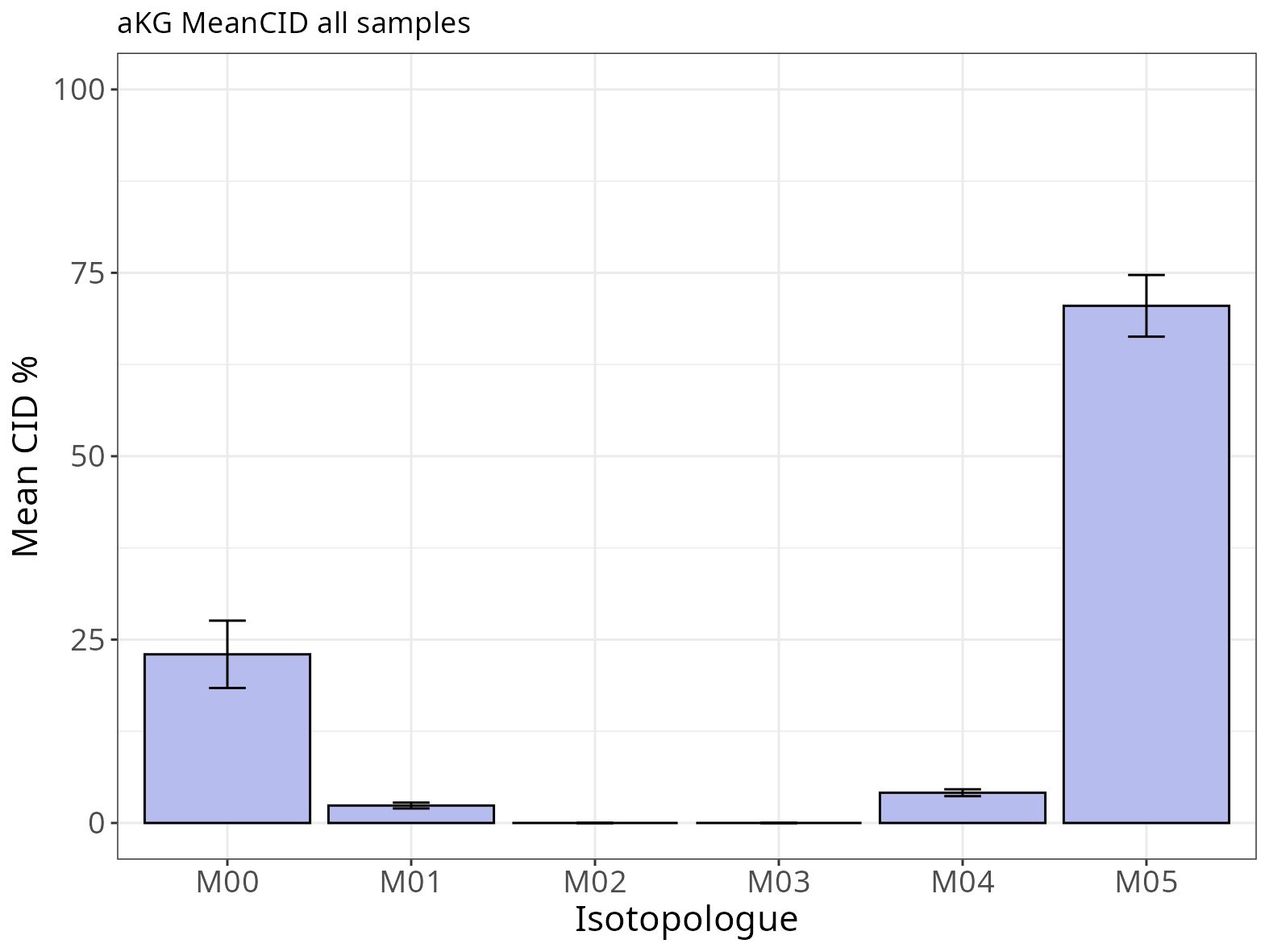

### CID_SAO_Benzoate.png

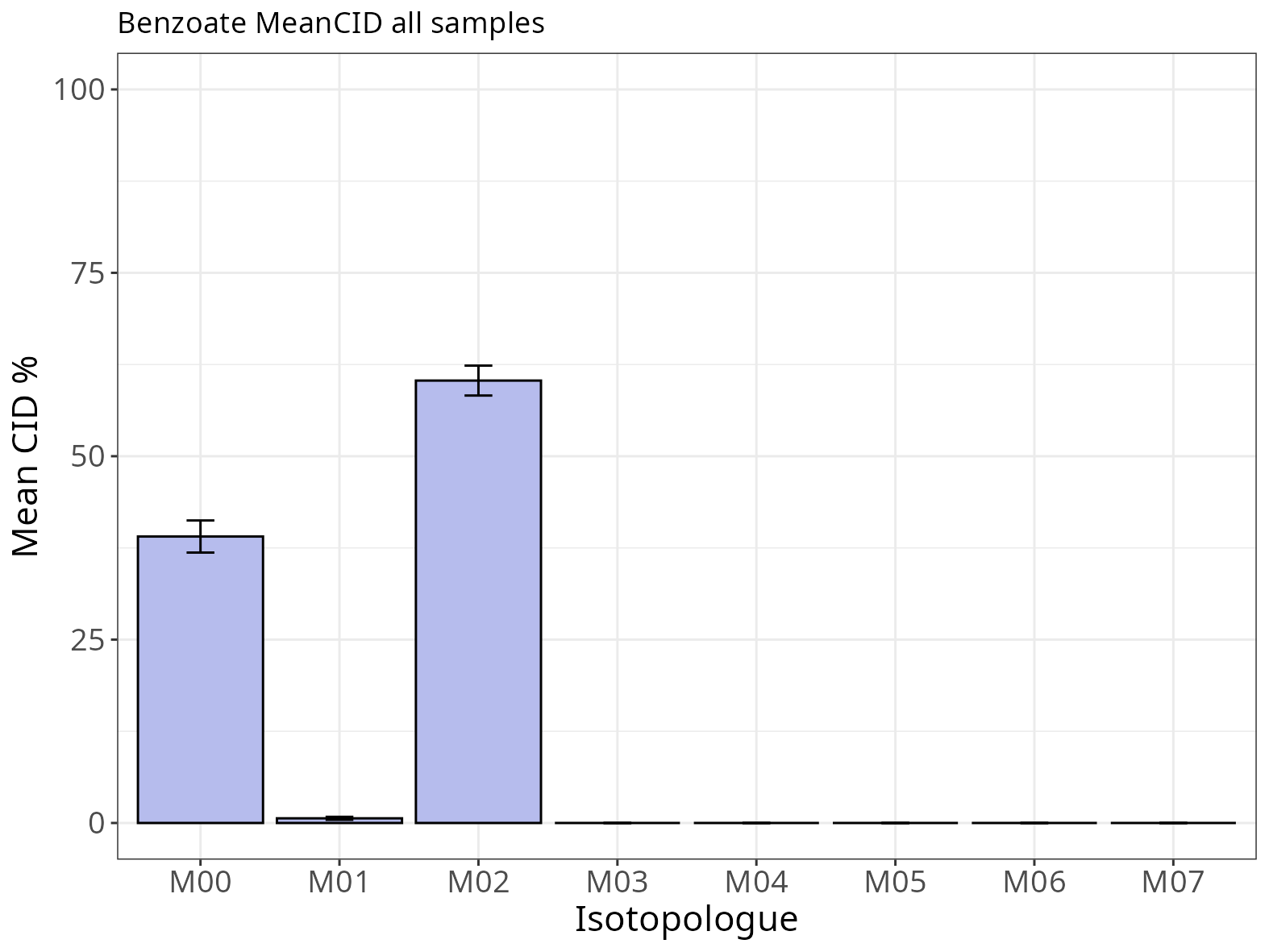

### CID_SAO_CisAco.png

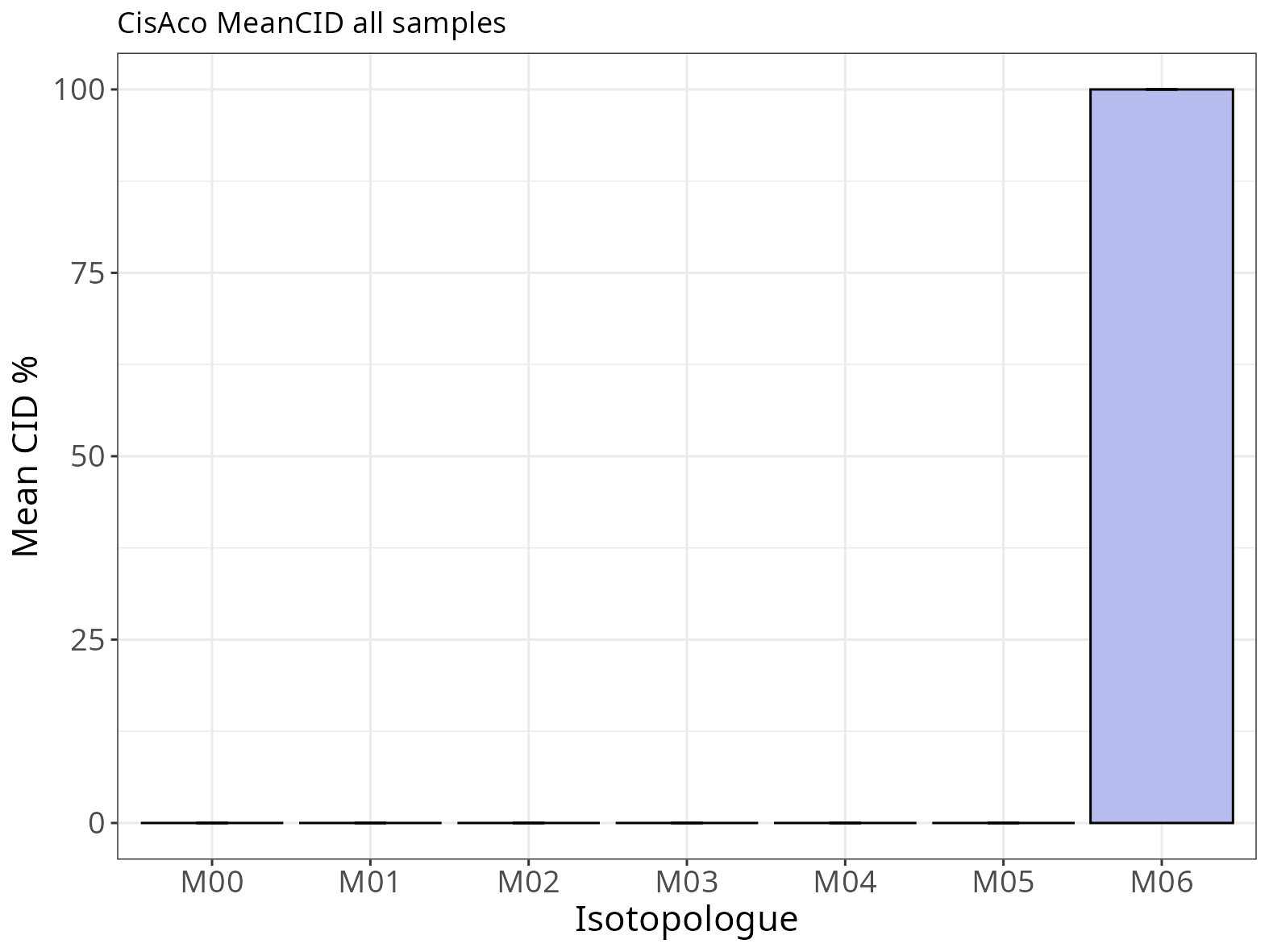

### CID_SAO_CitIsocit.png

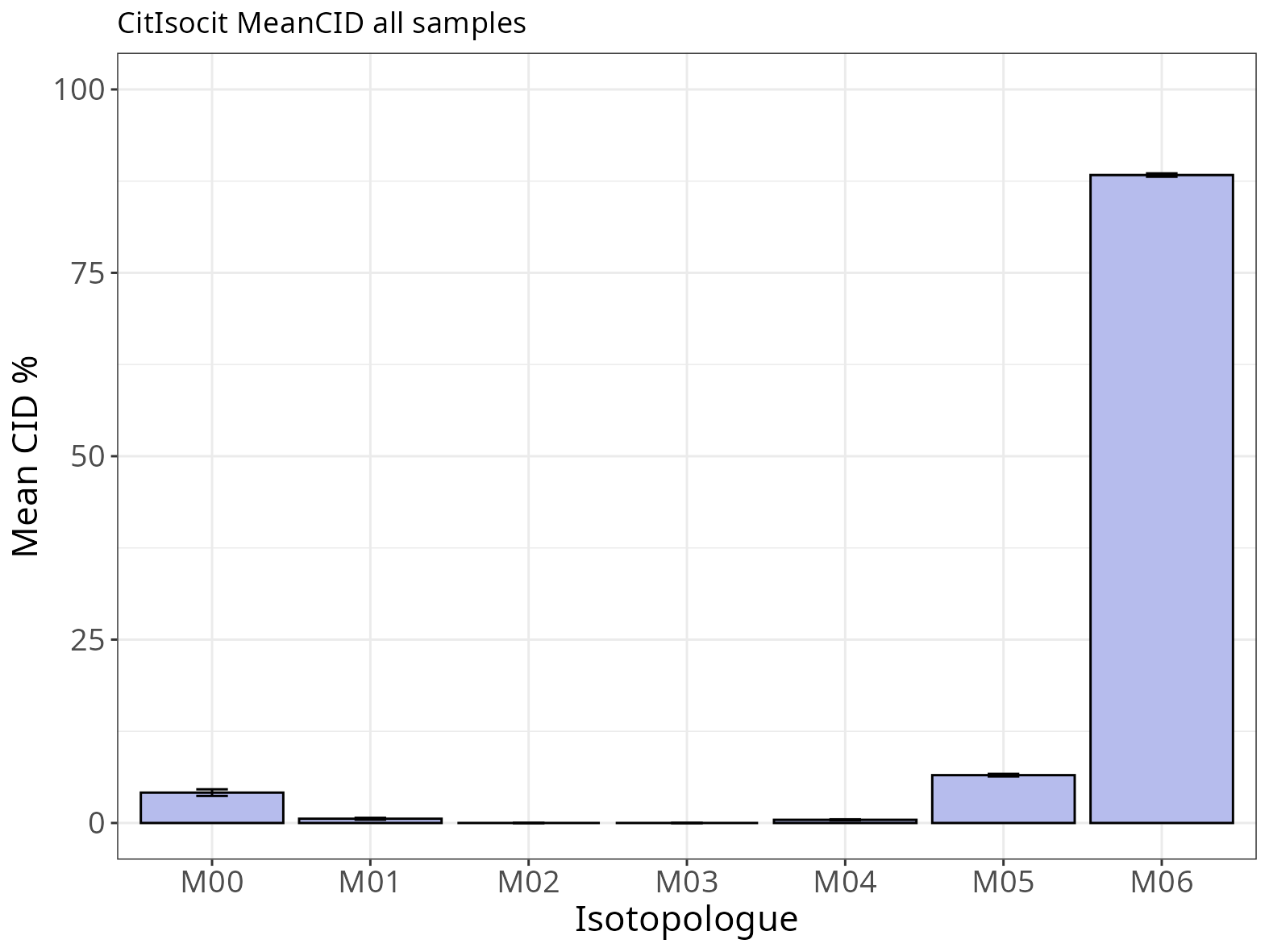

### CID_SAO_Citrate.png

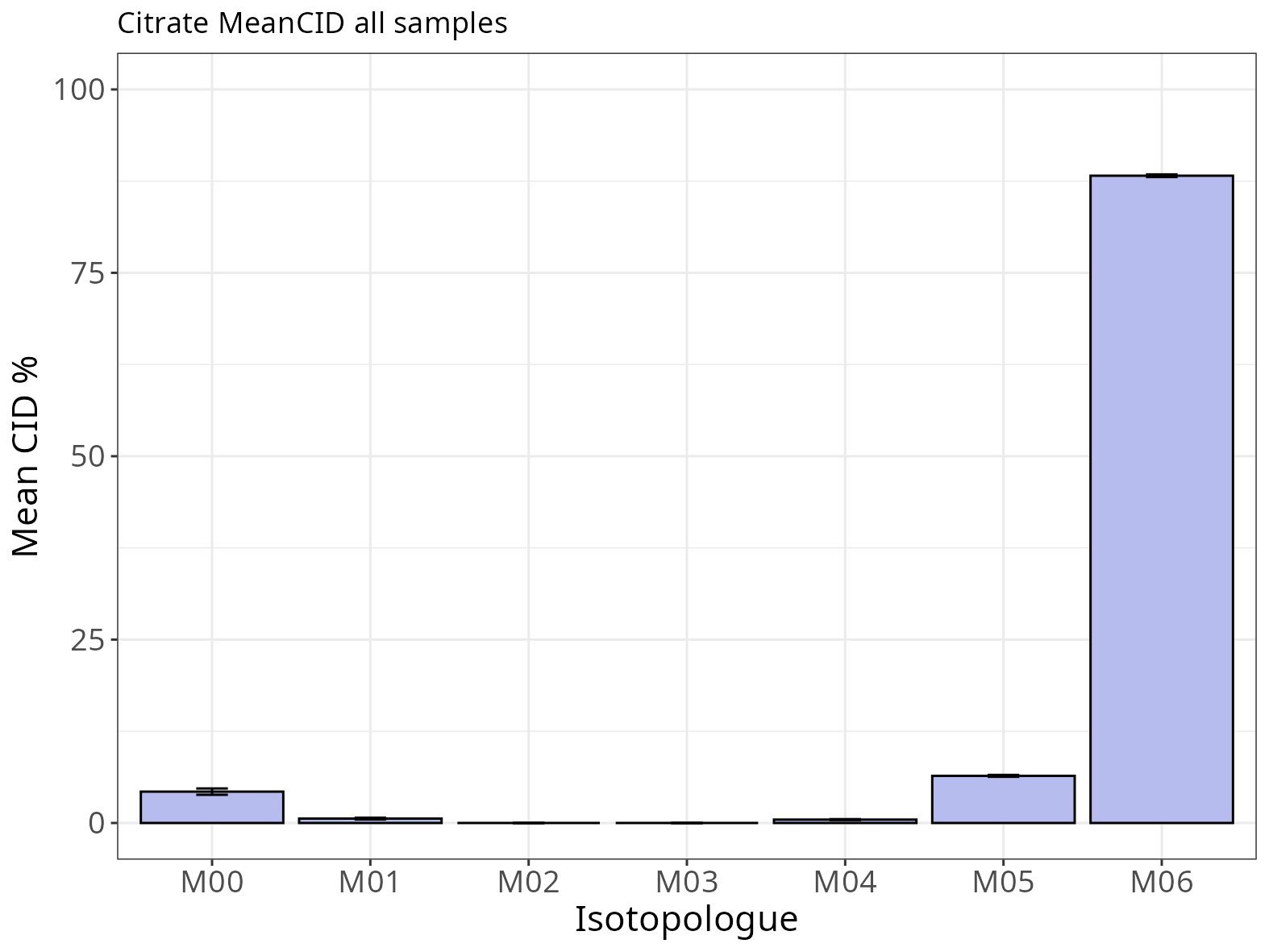

### CID_SAO_Fumarate.png

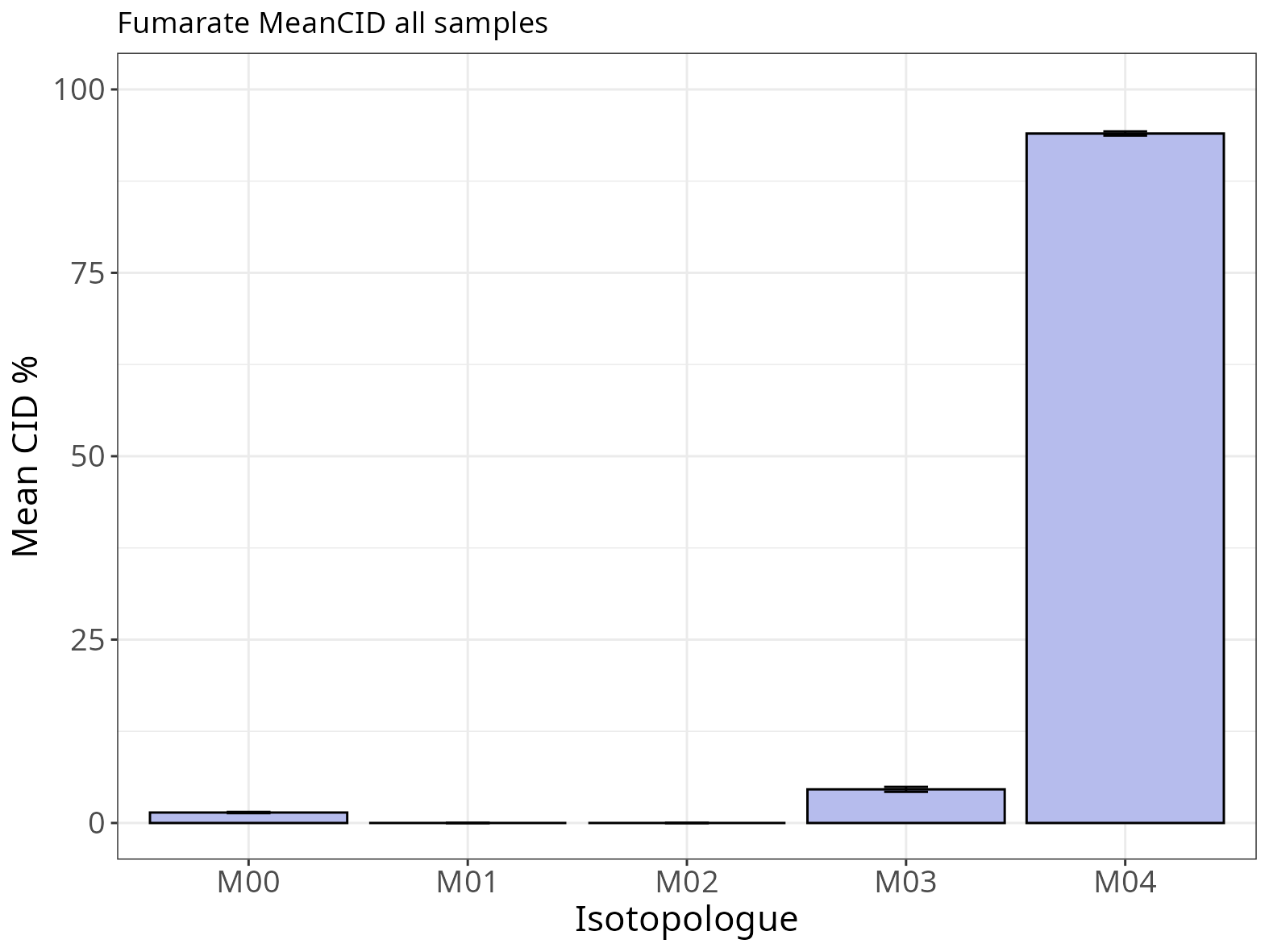

### CID_SAO_Isocit.png

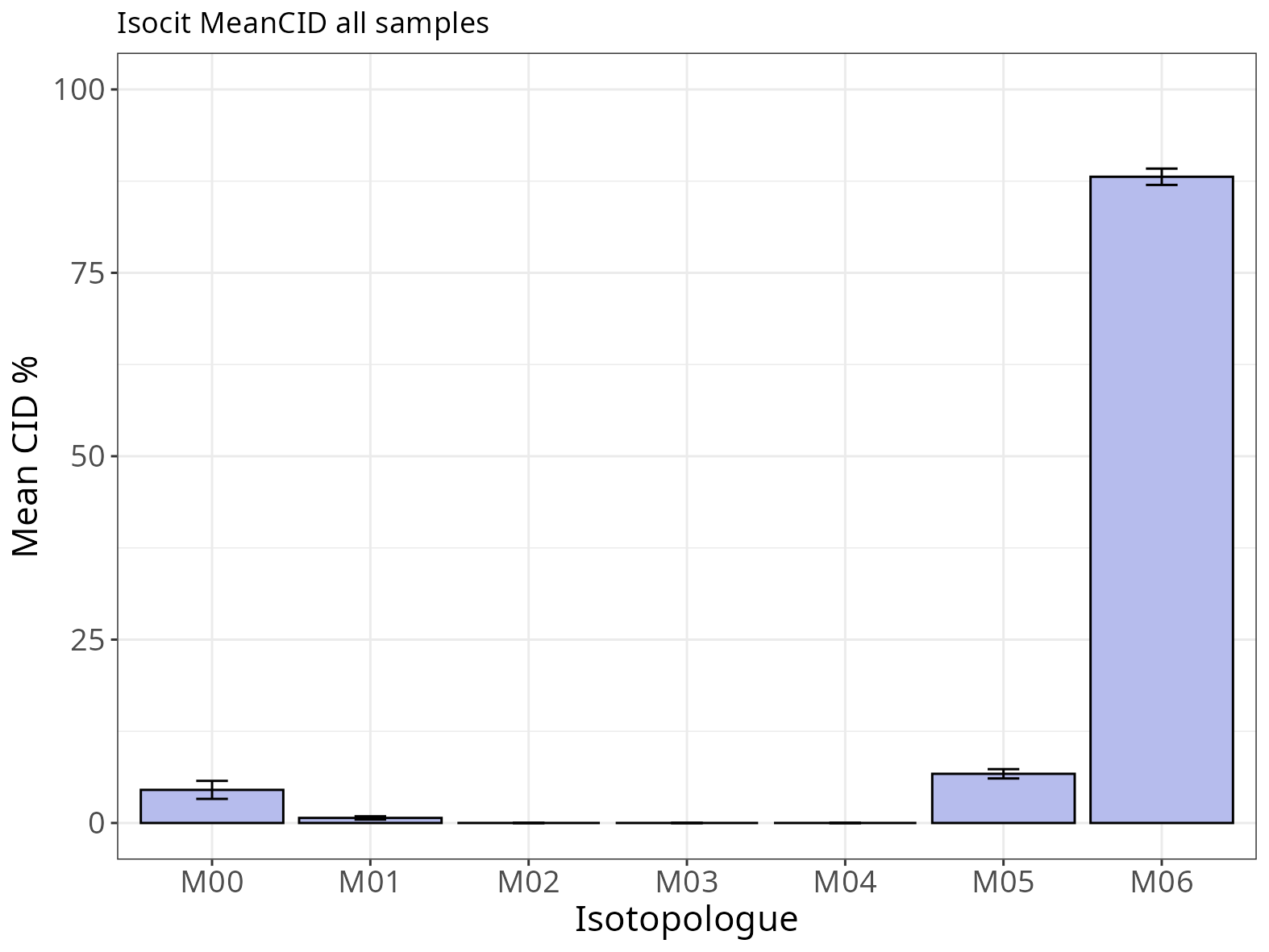

### CID_SAO_Lactate.png

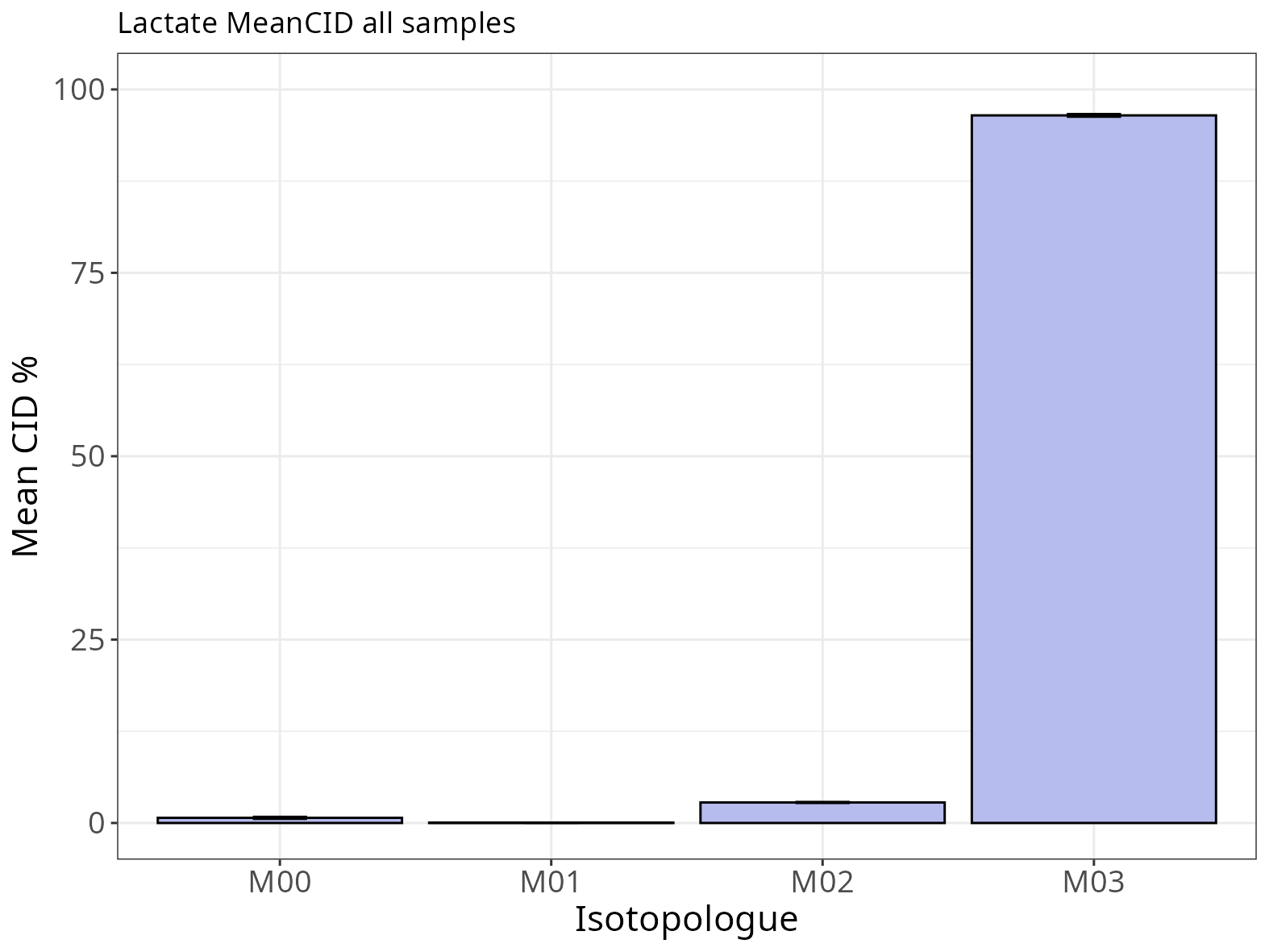

### CID_SAO_Malate.png

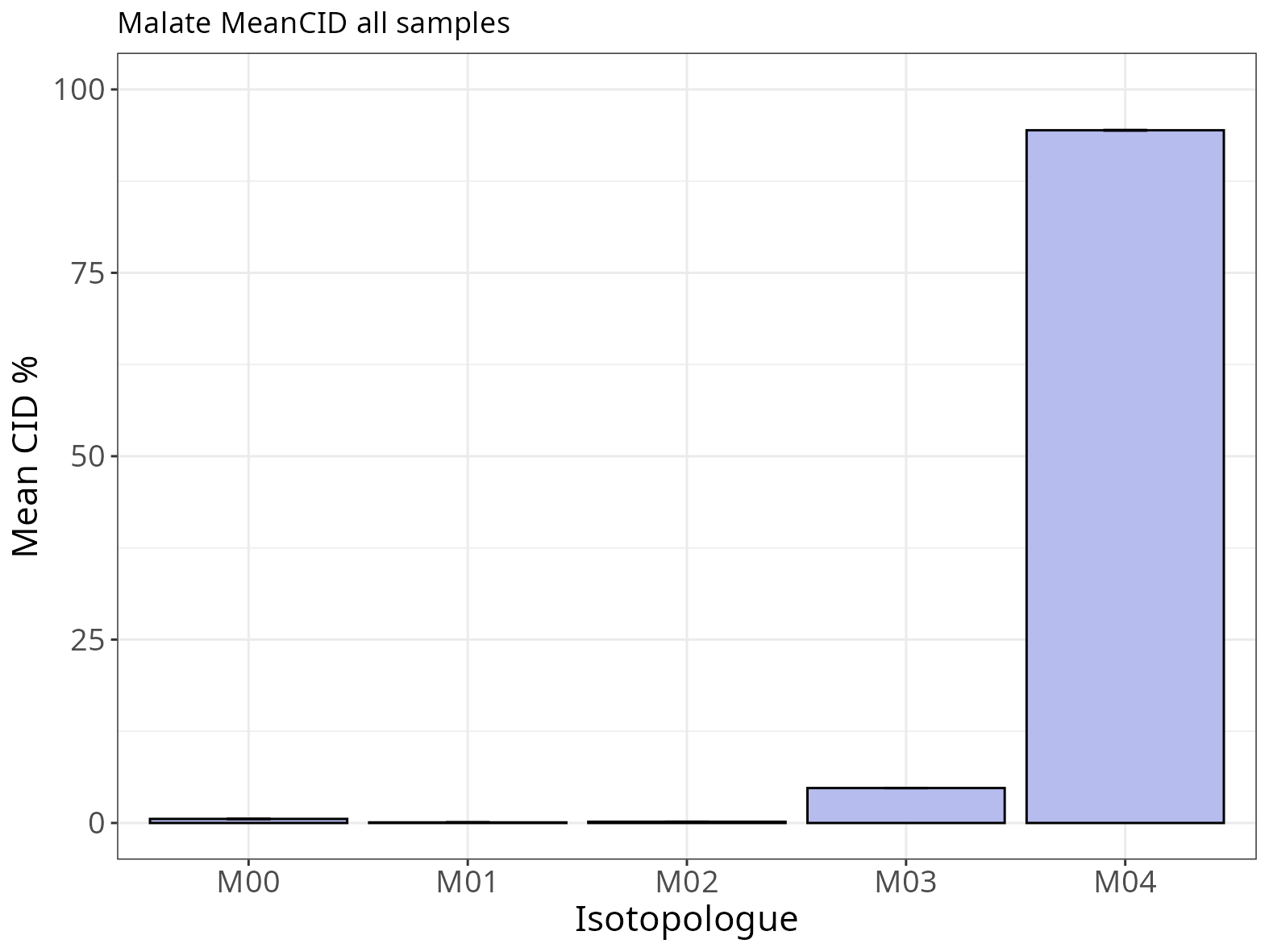

### CID_SAO_Maleate.png

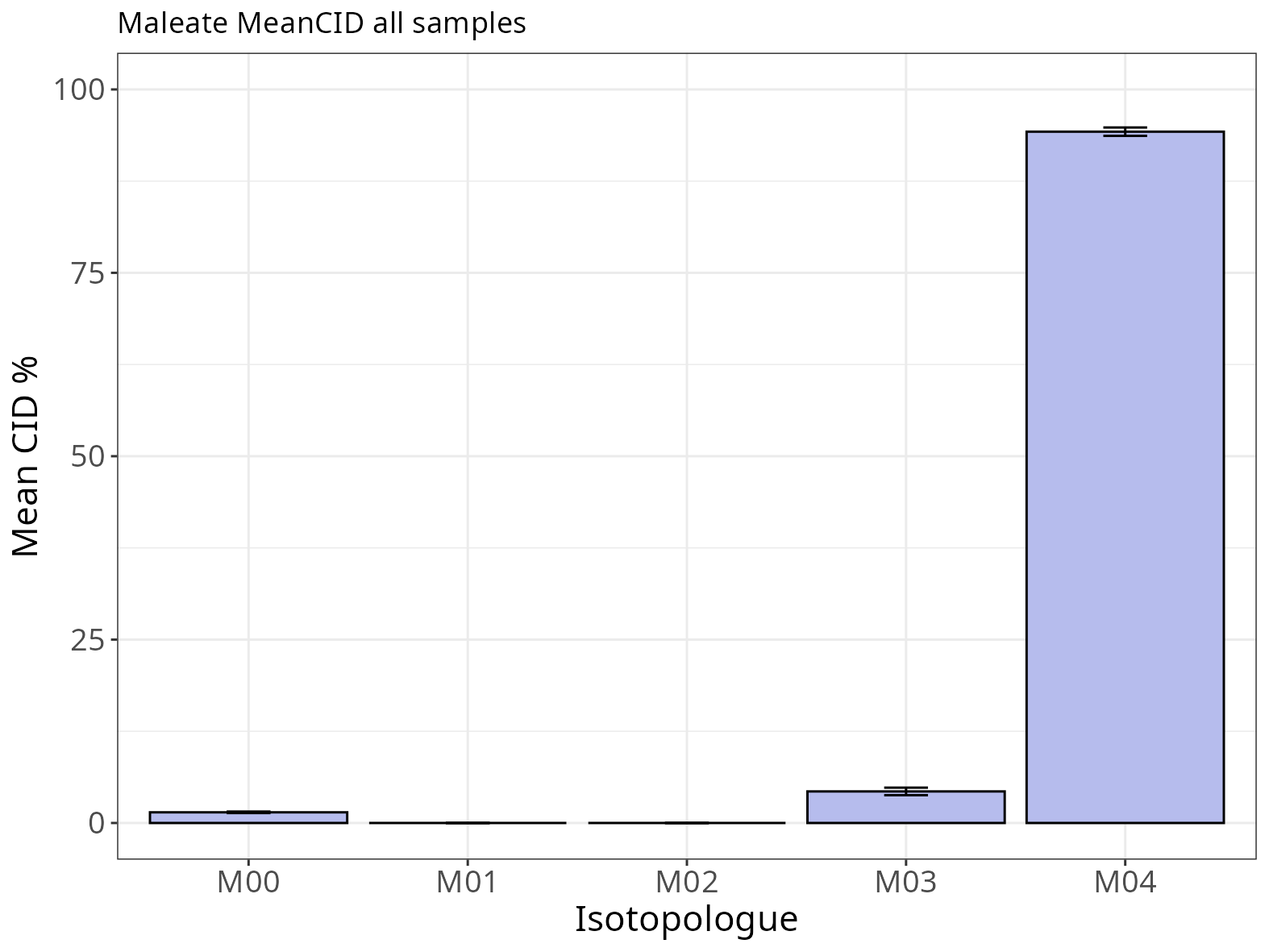

### CID_SAO_Orotate.png

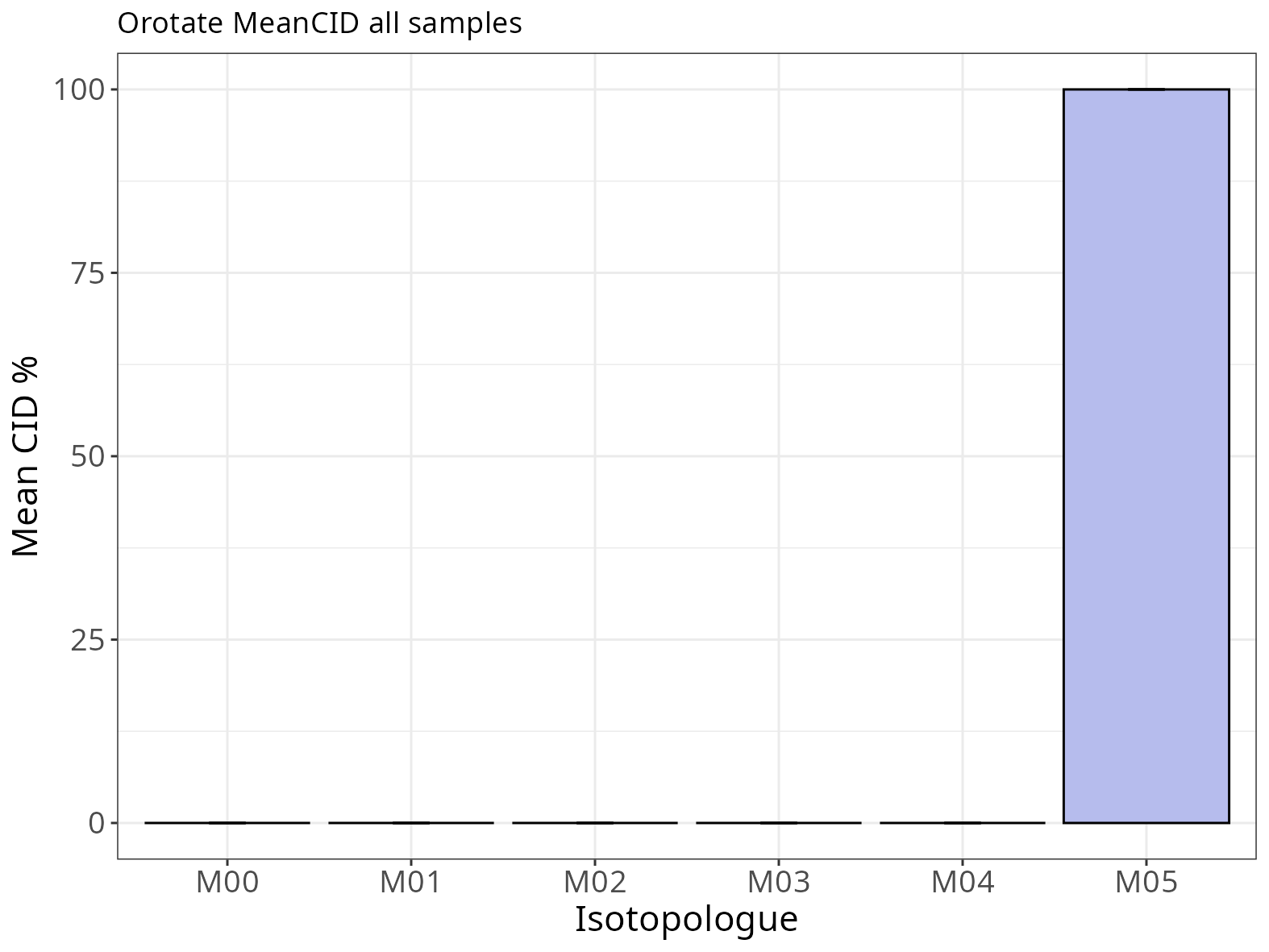

### CID_SAO_Pyruvate.png

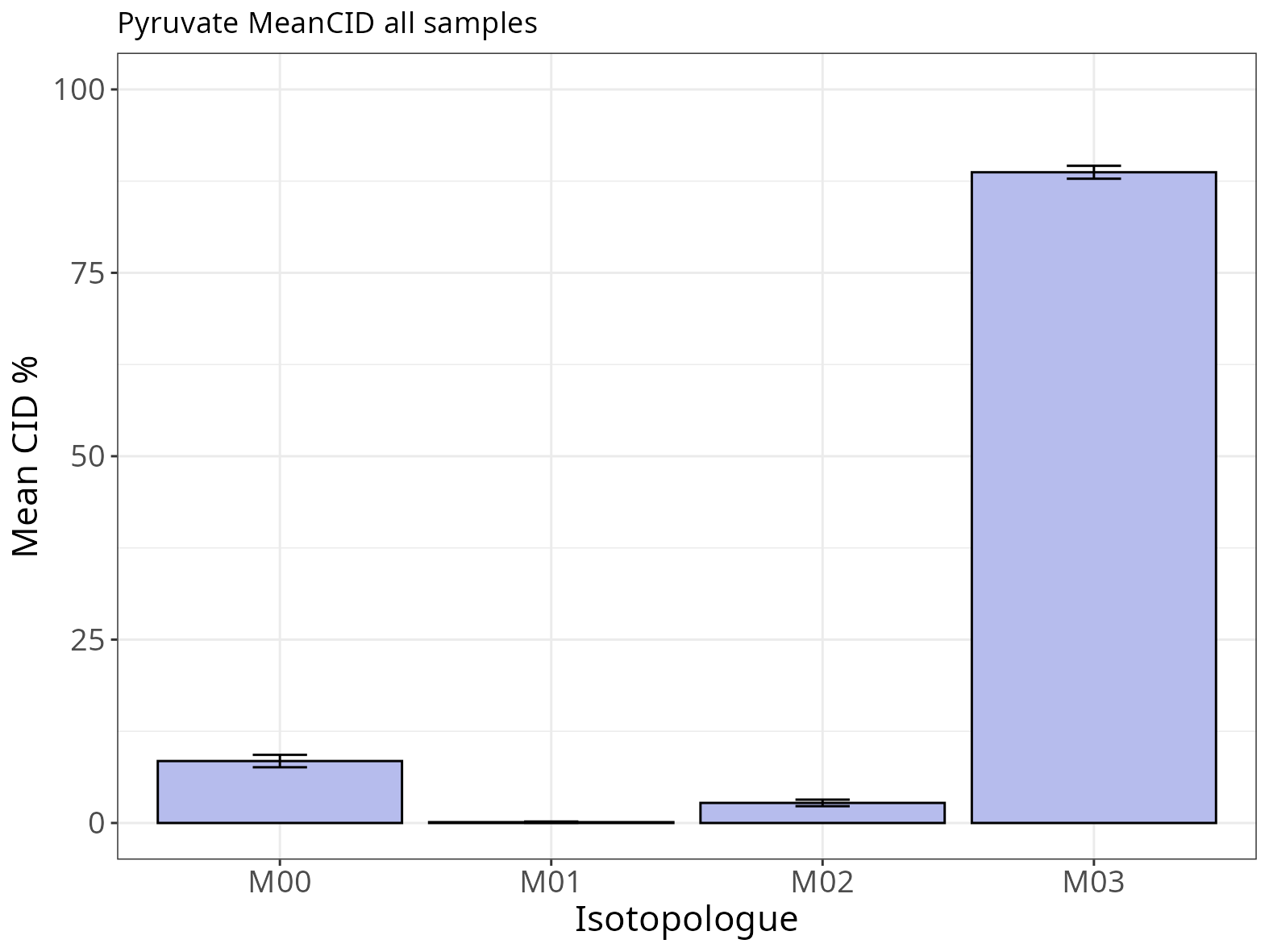

### CID_SAO_Quinate.png

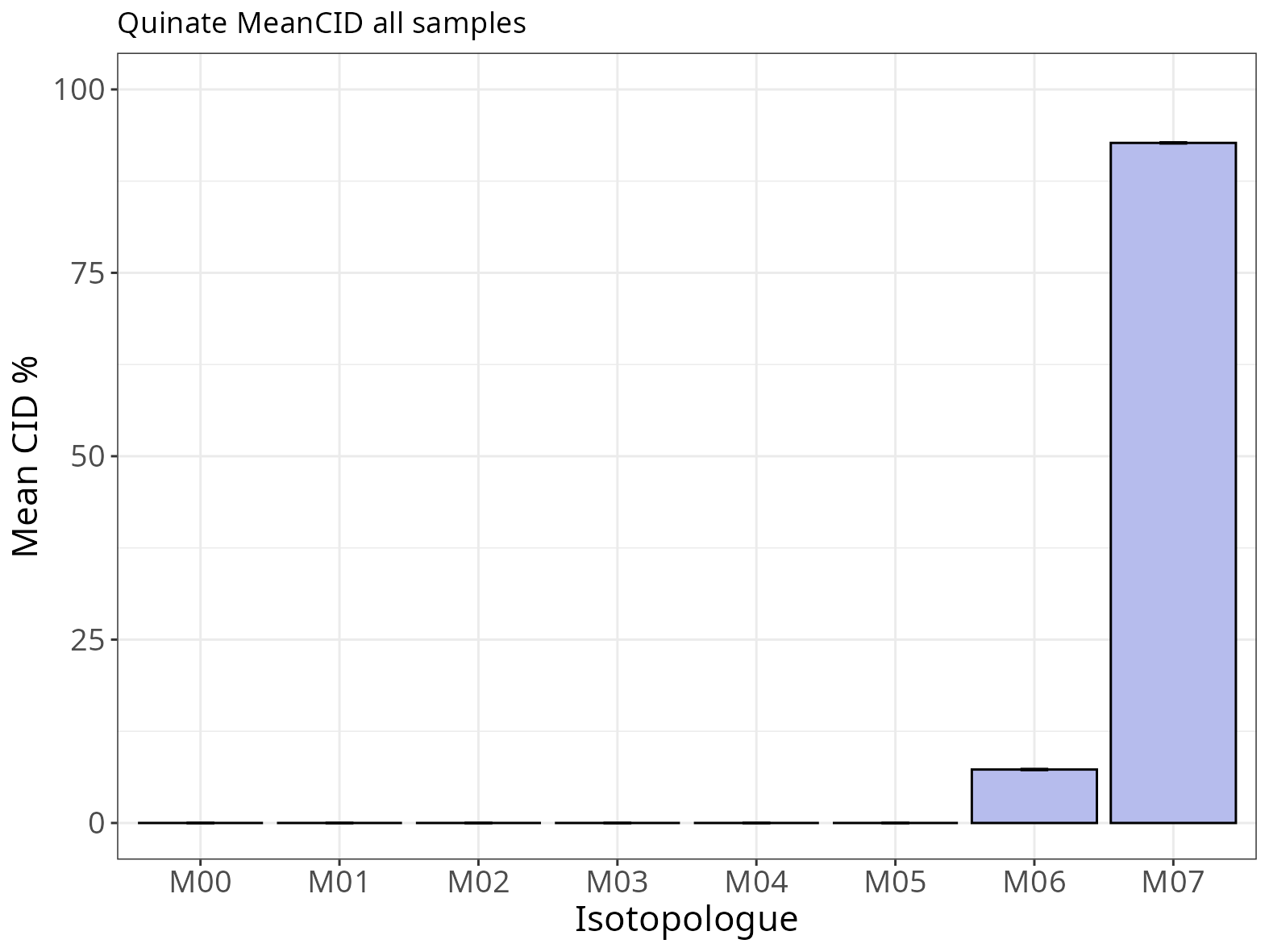

### CID_SAO_Shikimate.png

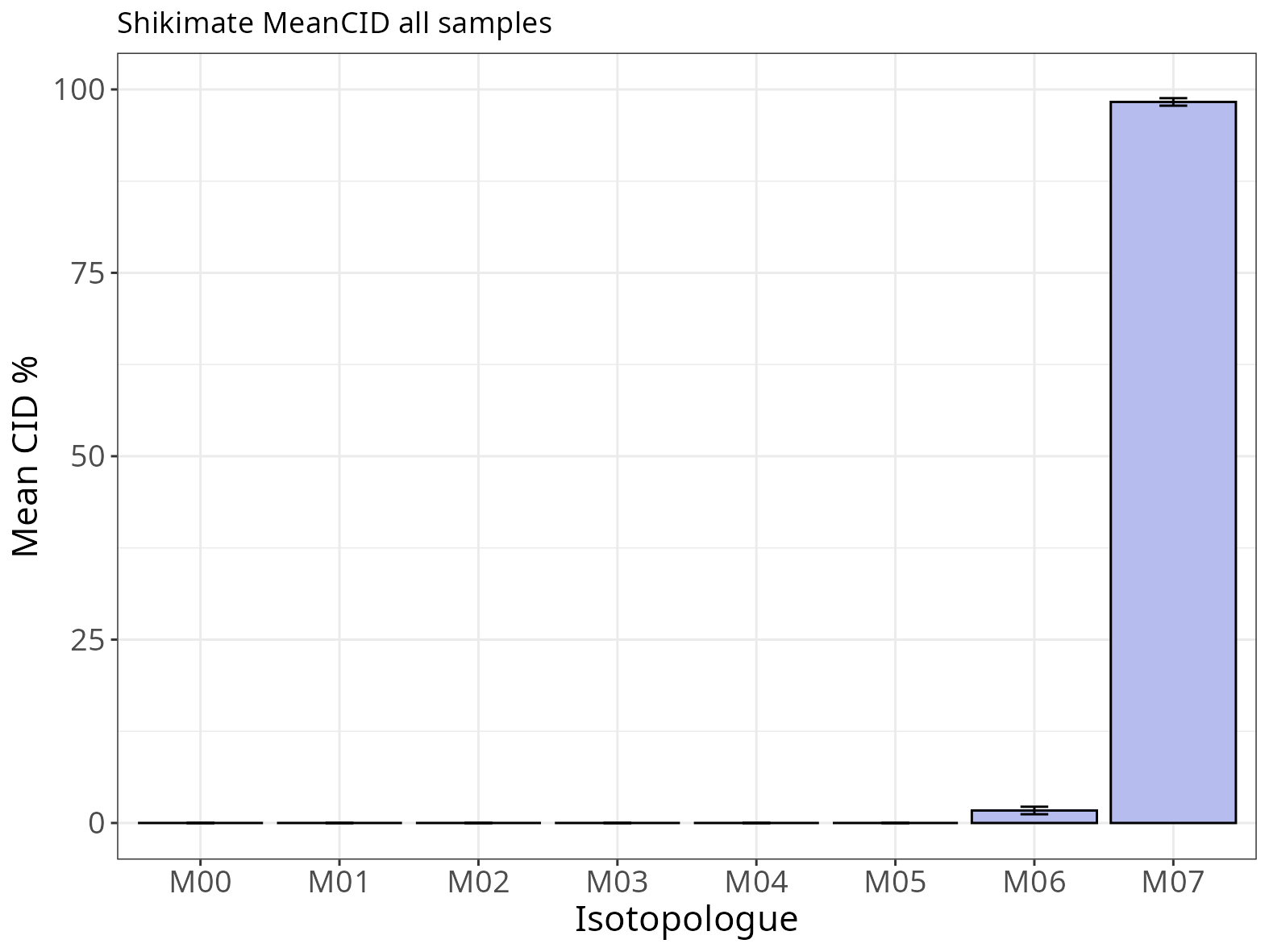

### CID_SAO_Succ.png

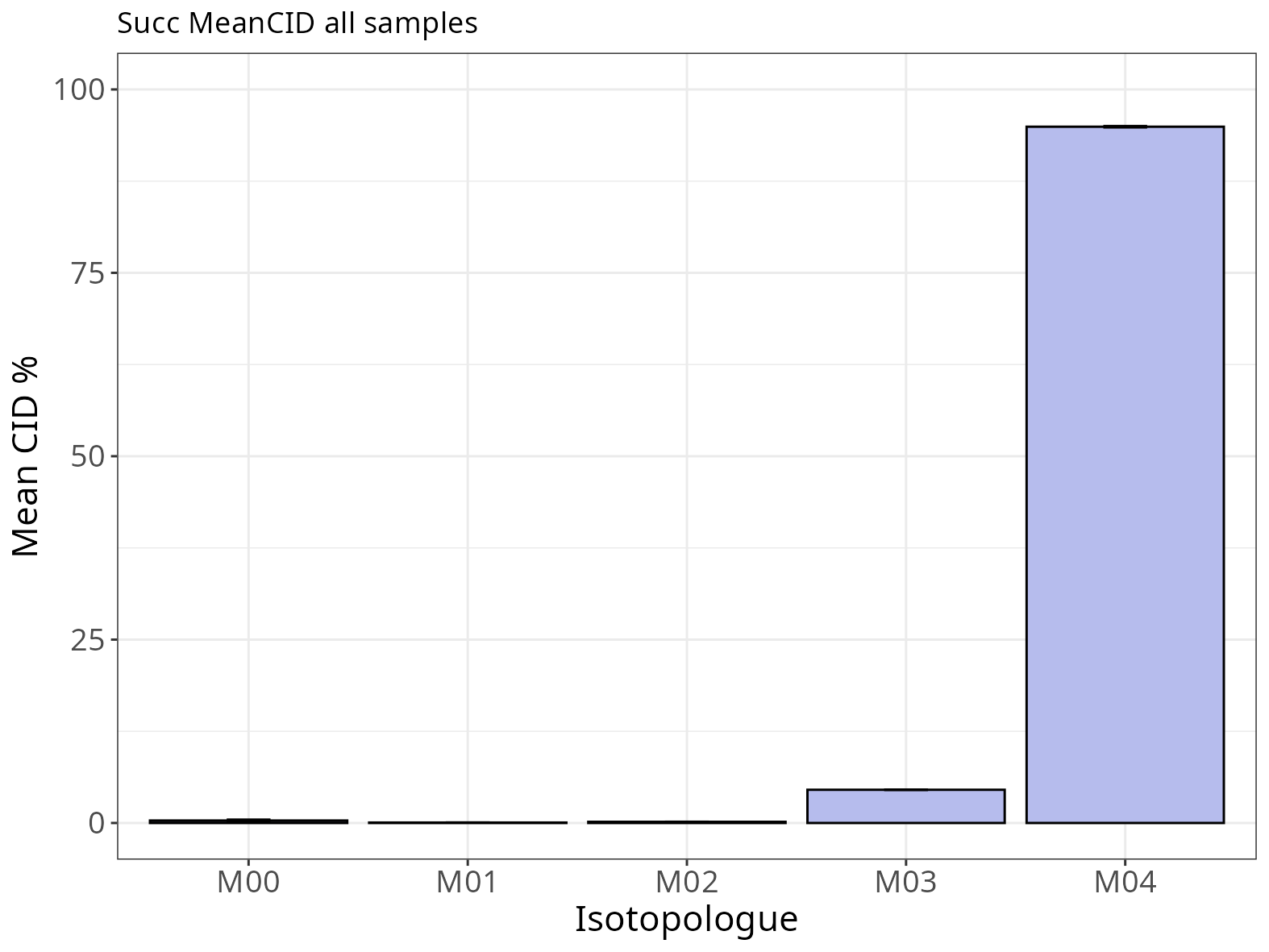

### CID_SCP_2PG_3PG.png

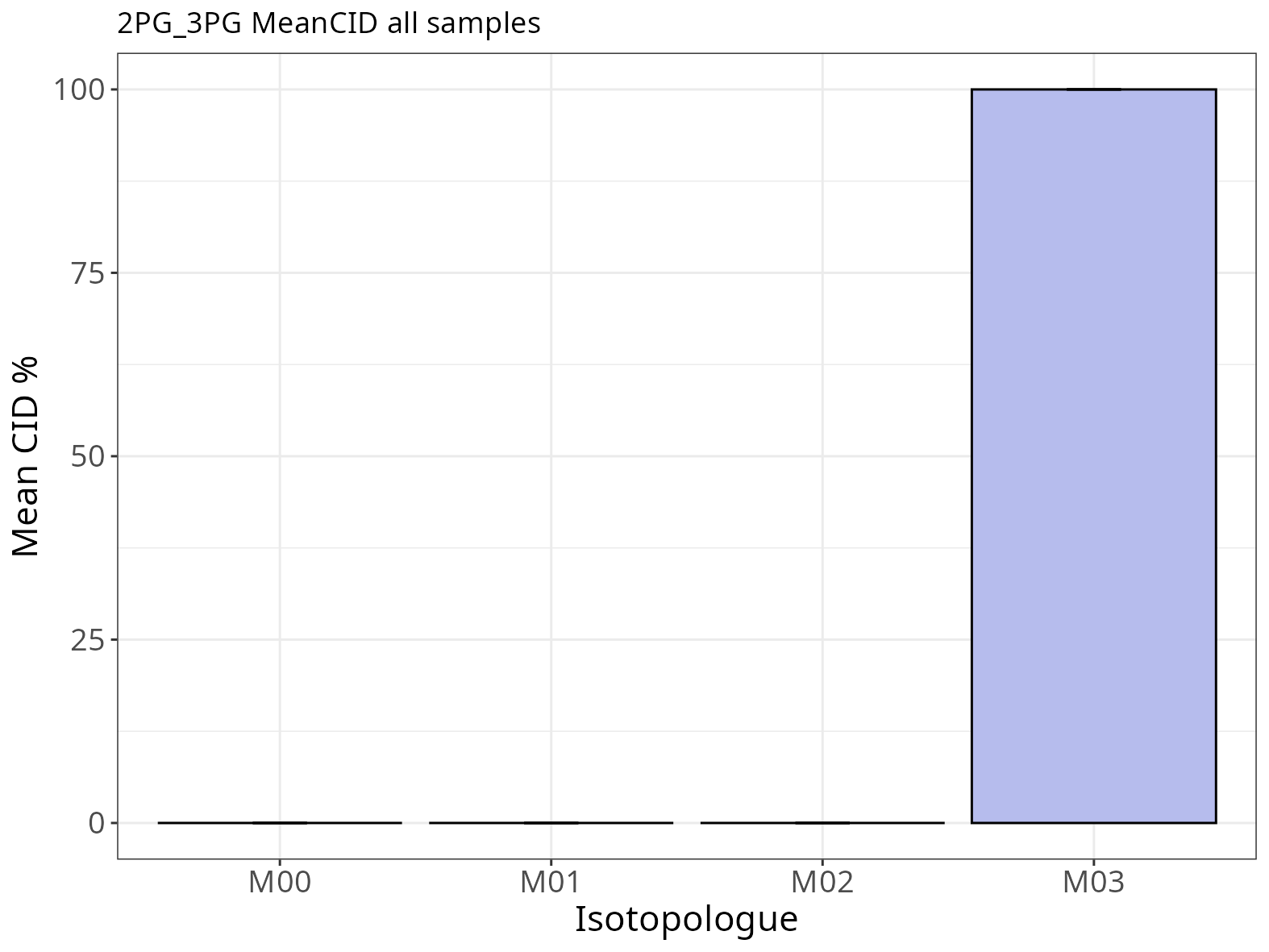

### CID_SCP_6PG.png

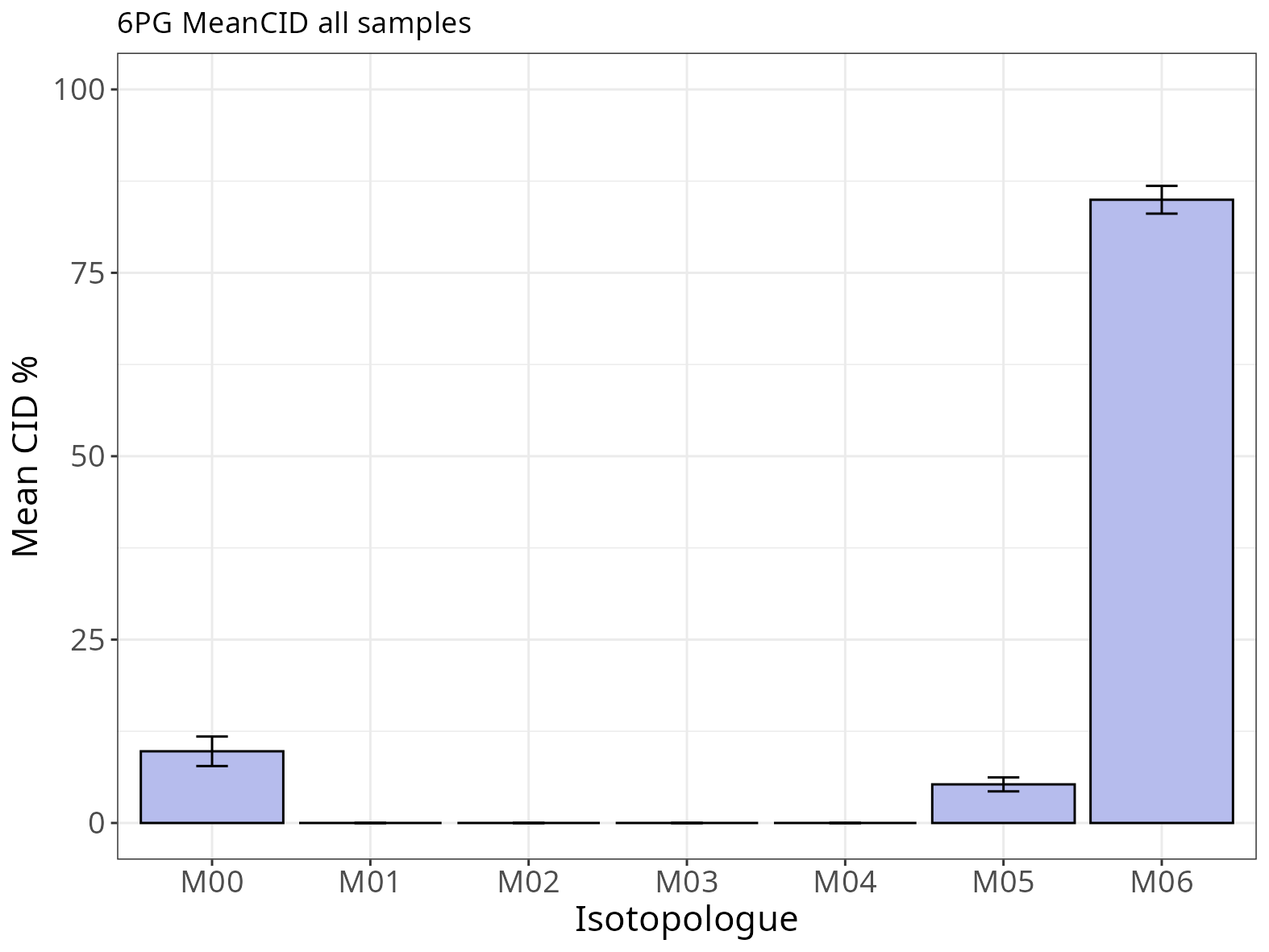

### CID_SCP_DRib5P.png

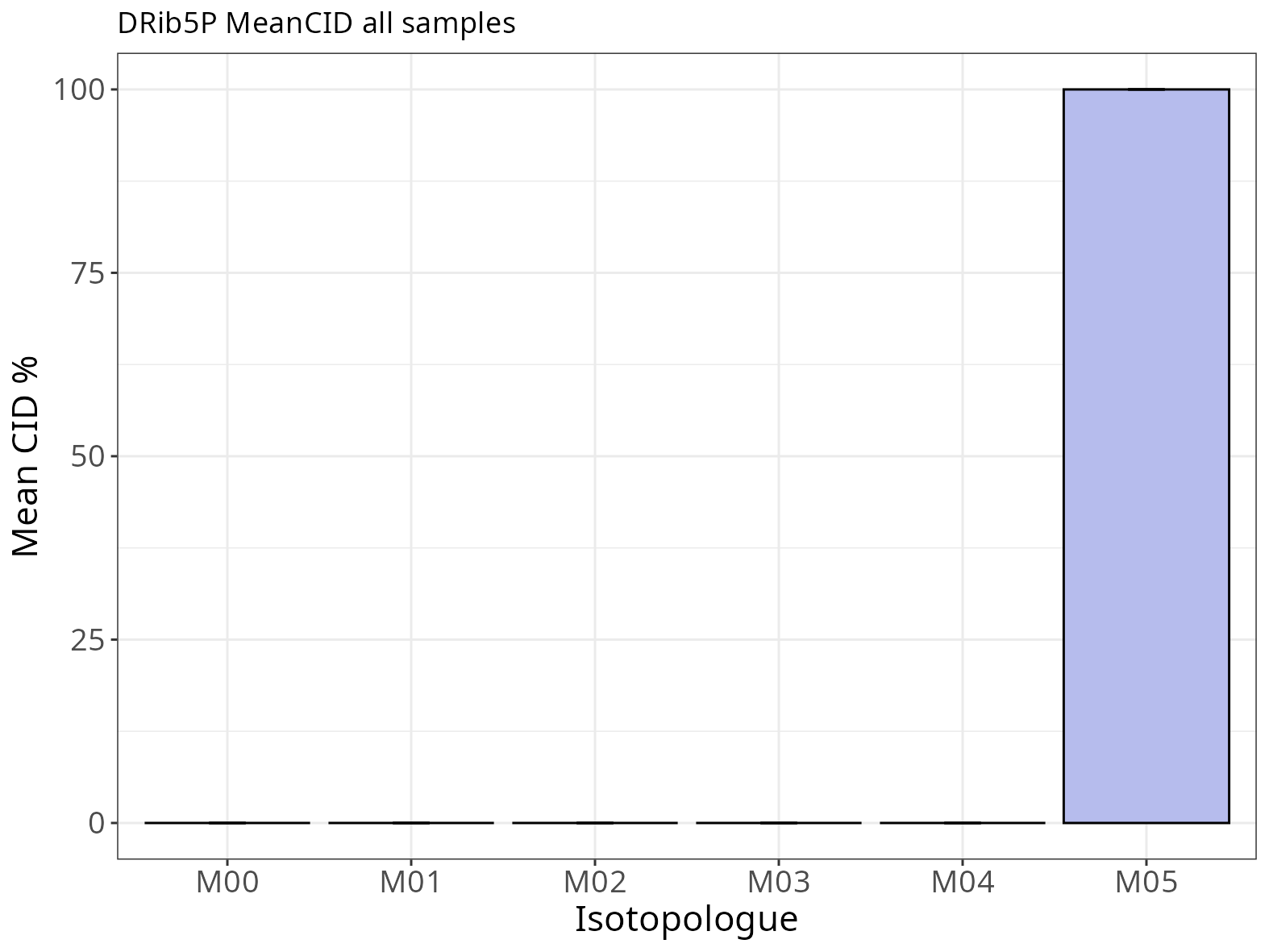

### CID_SCP_Fru6P.png

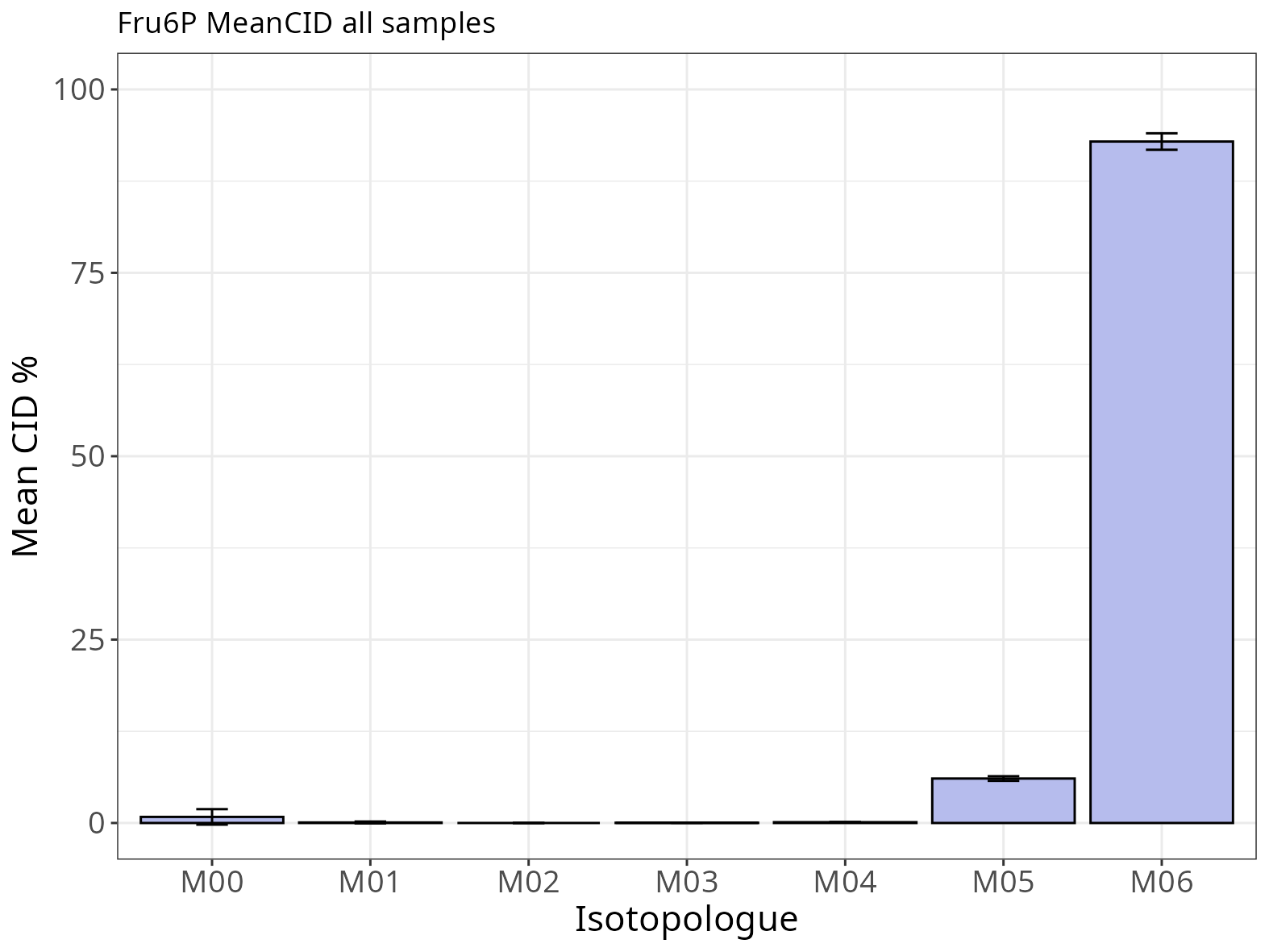

### CID_SCP_FruBP.png

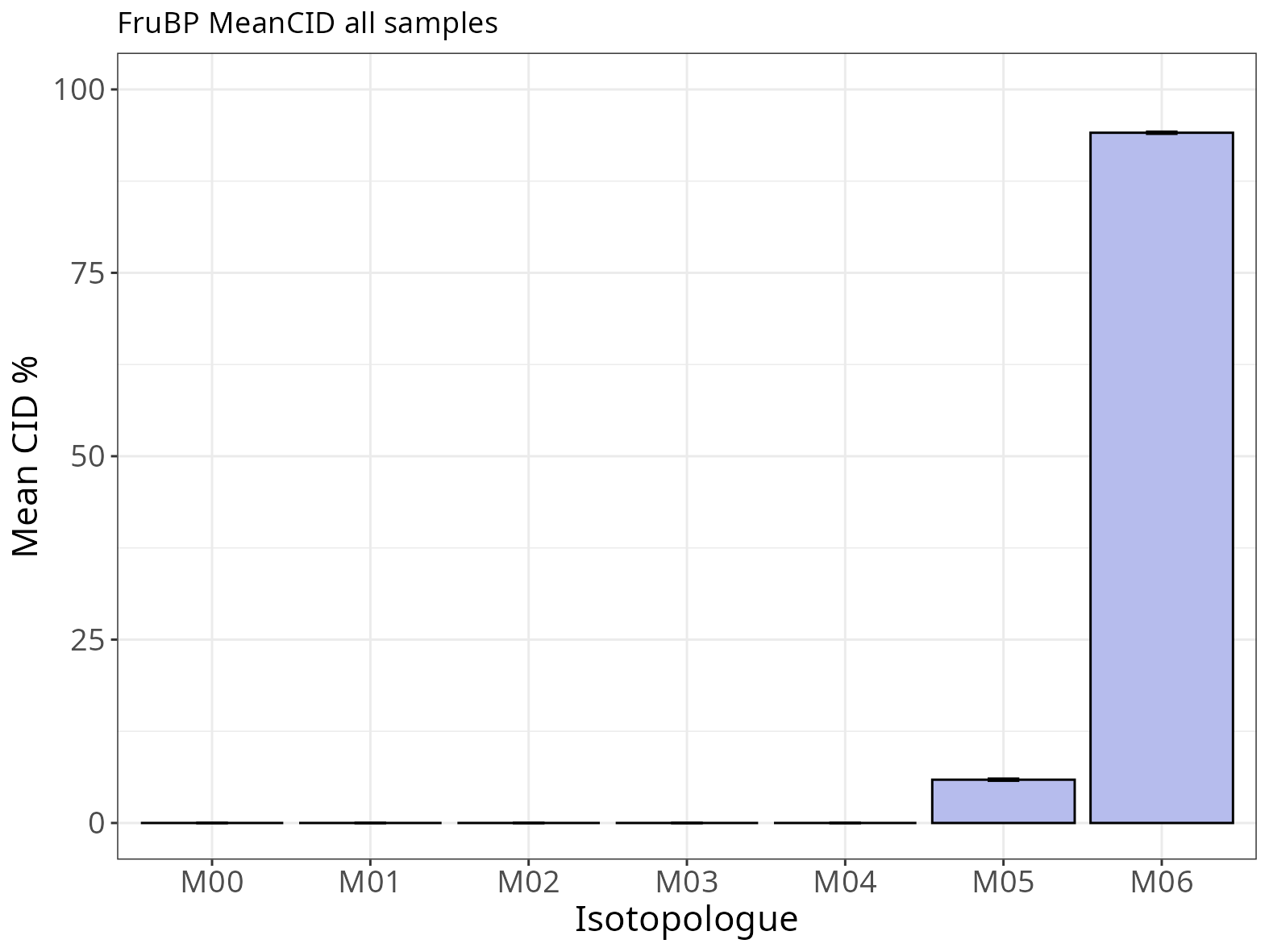

### CID_SCP_GalN1P.png

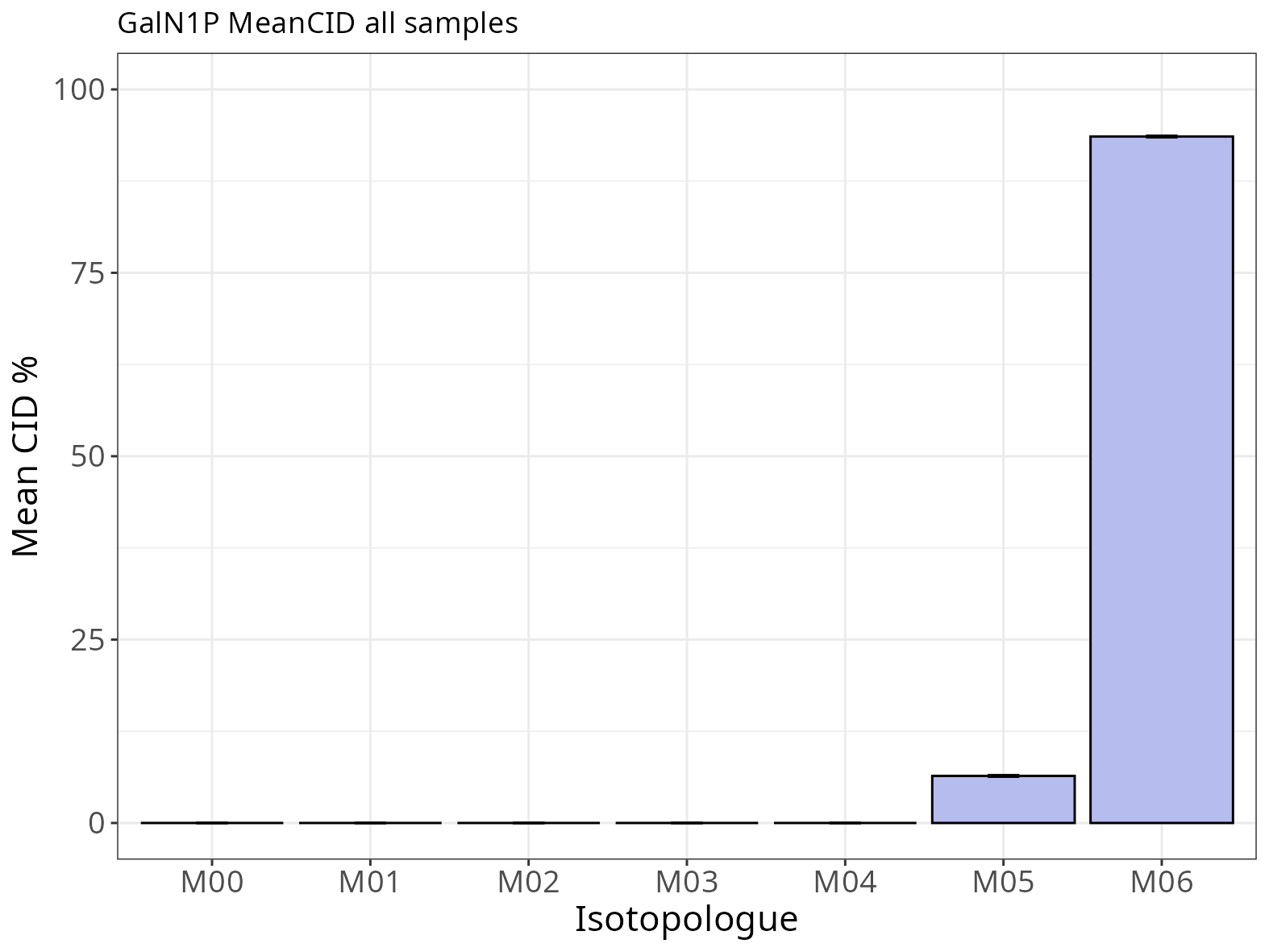

### CID_SCP_Glc1P.png

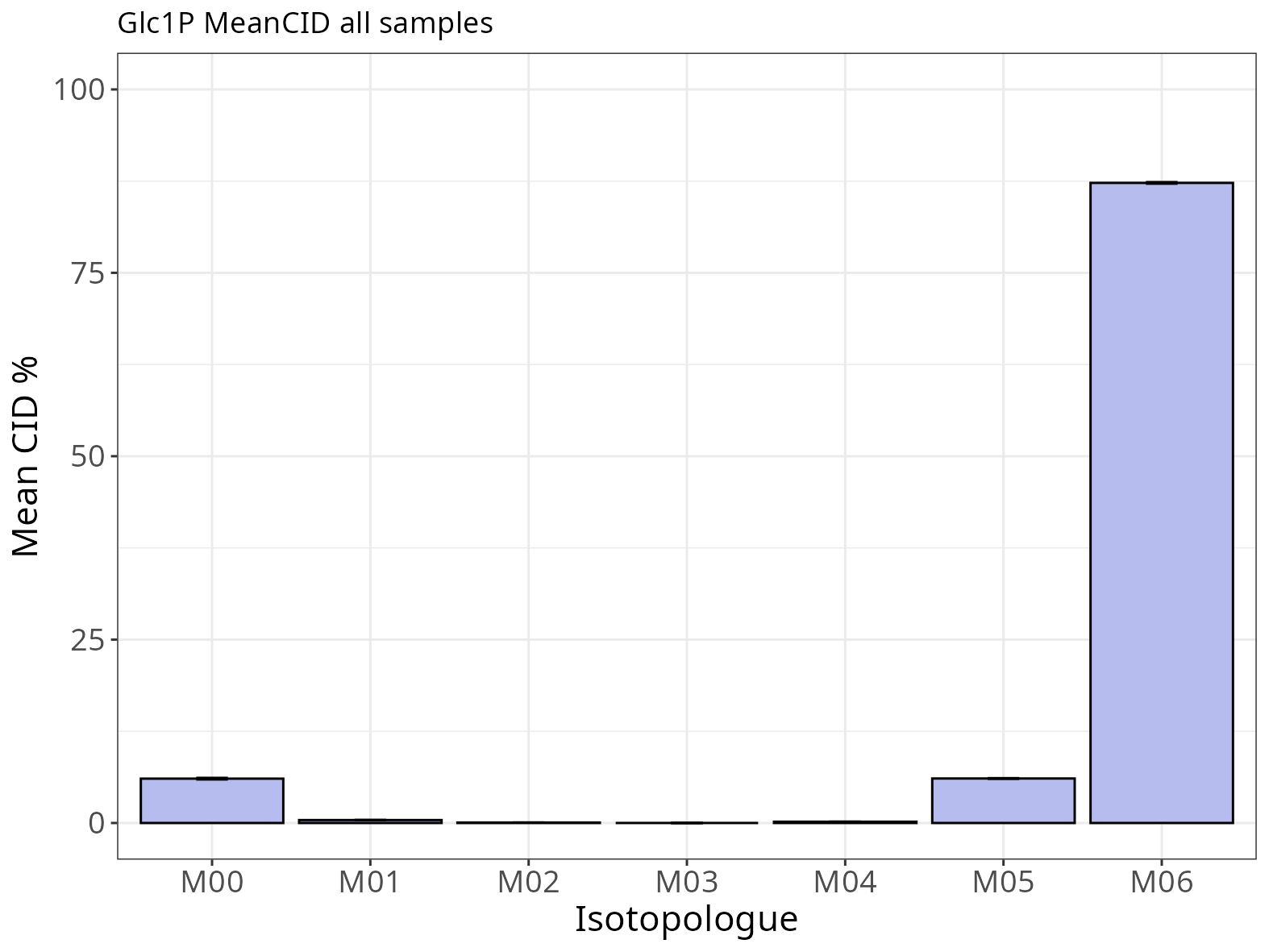

### CID_SCP_Glc6P.png

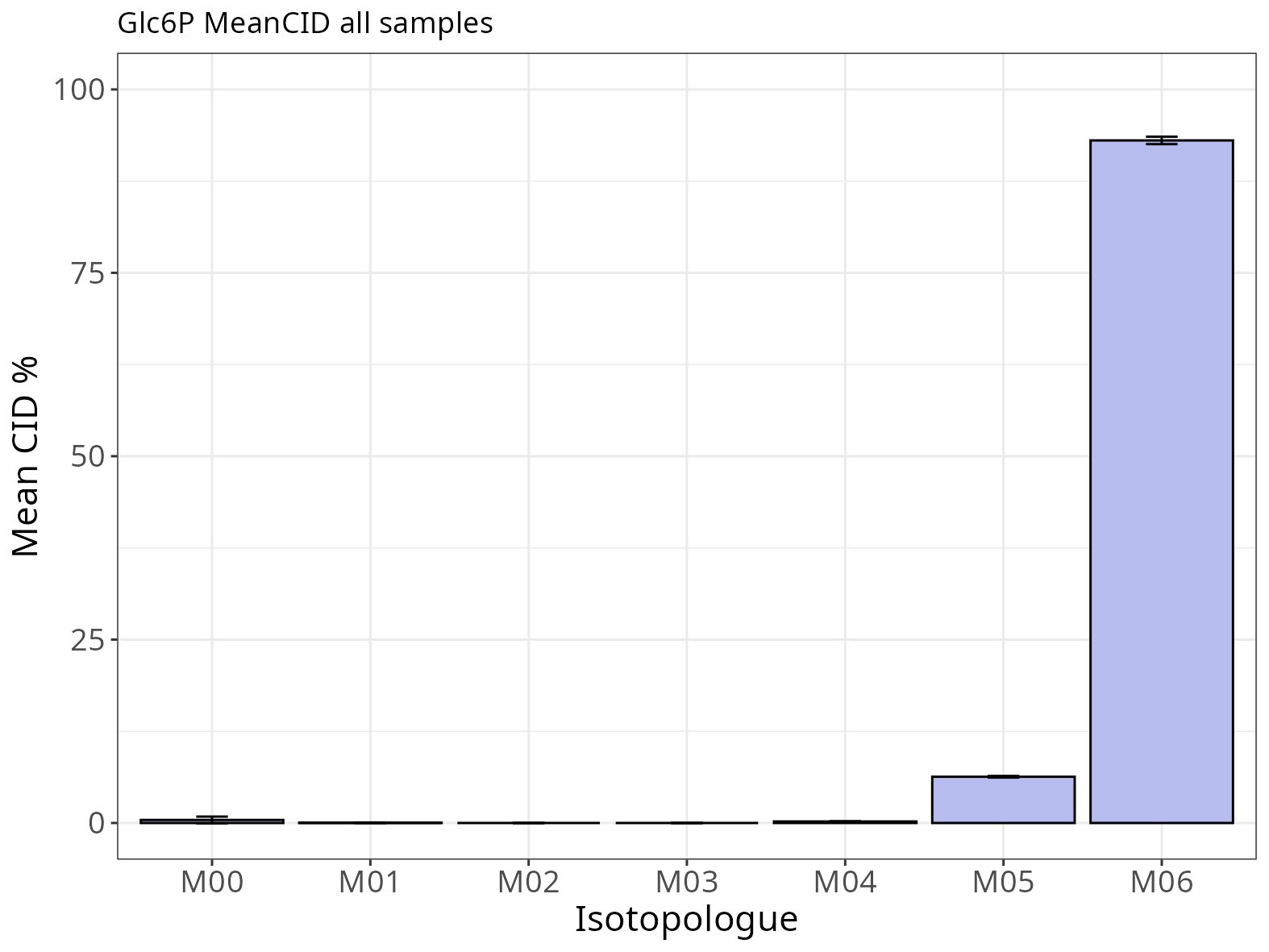

### CID_SCP_GlcN6P.png

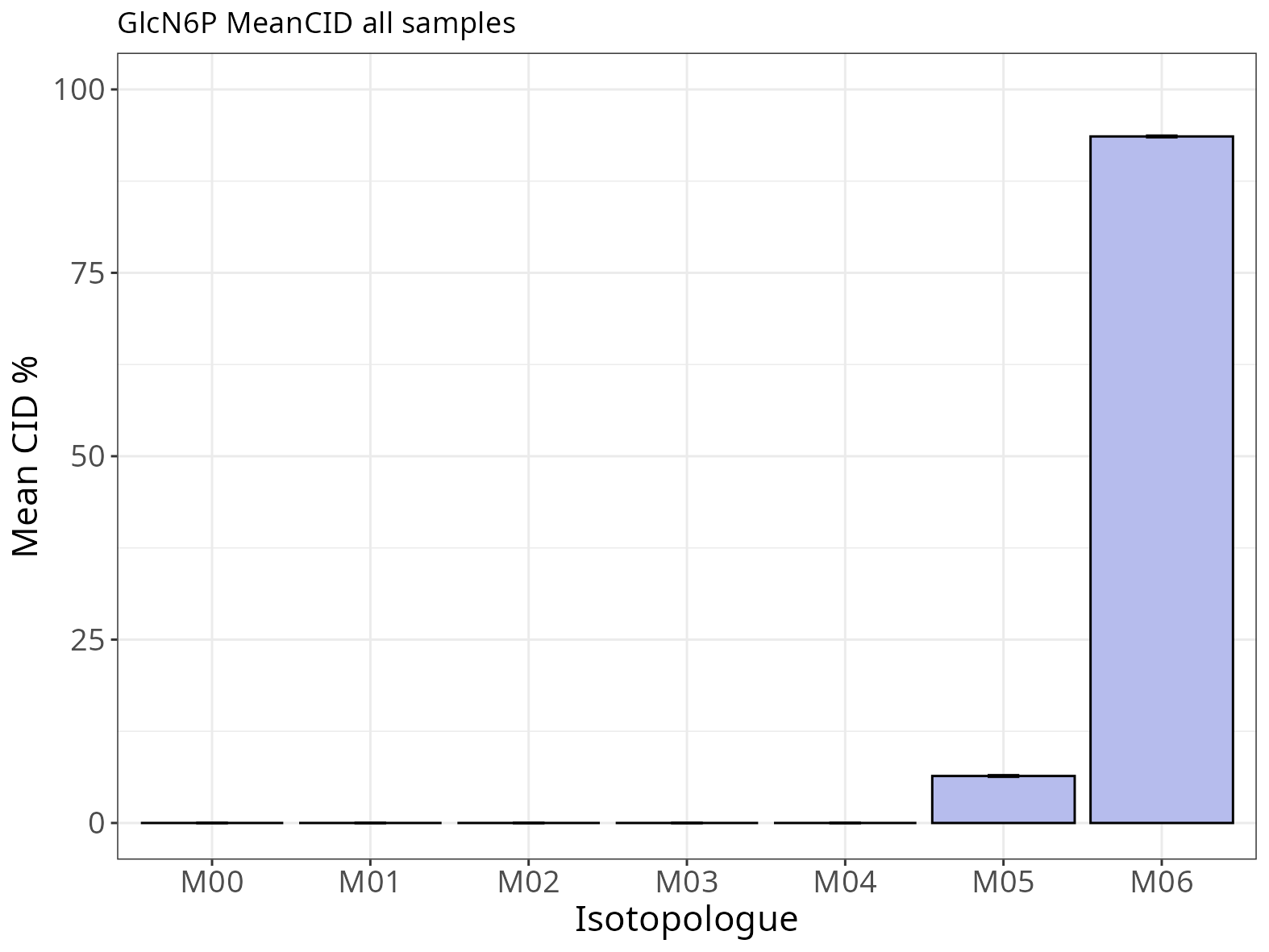

### CID_SCP_GlcNAc1P.png

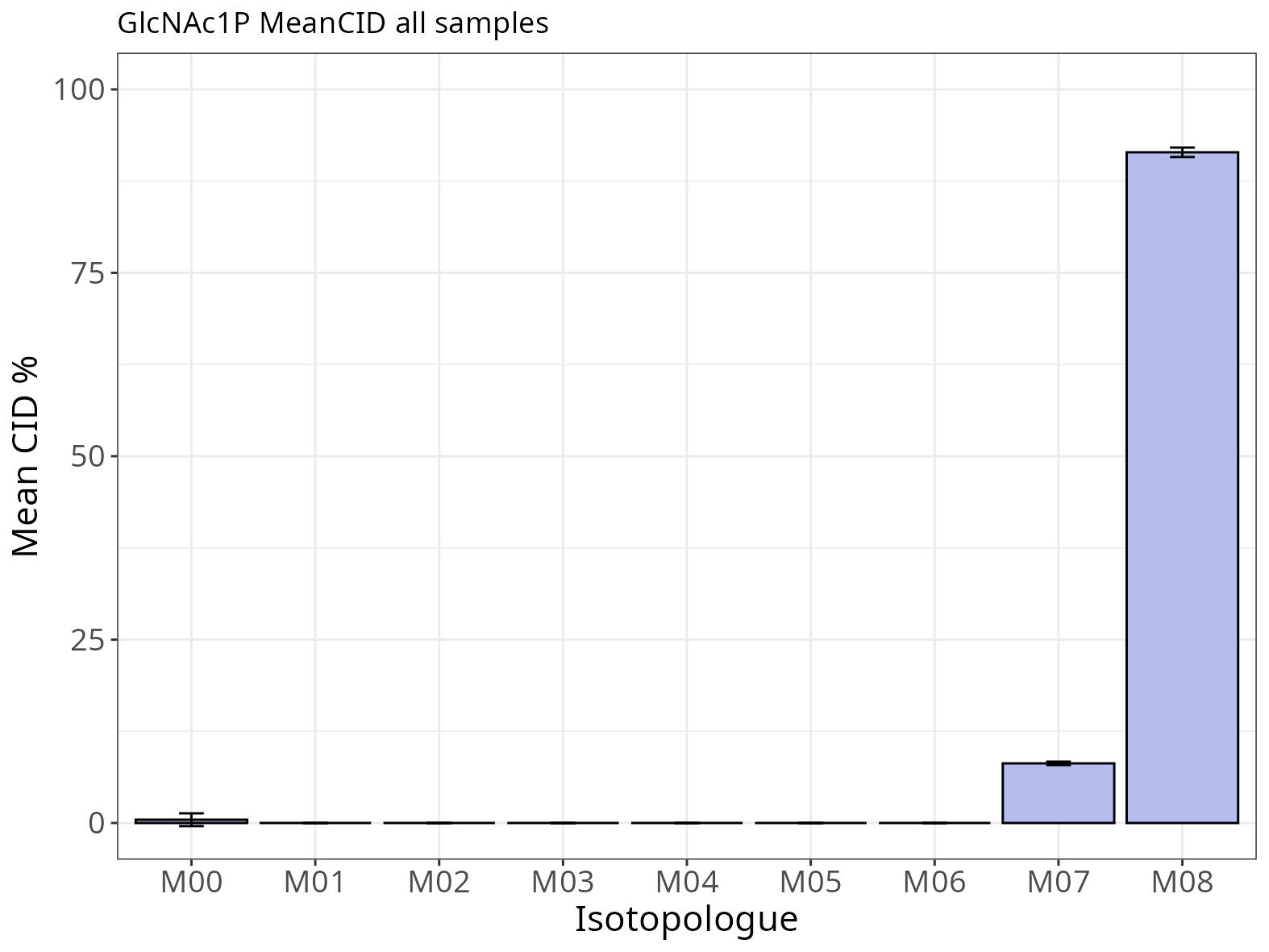

### CID_SCP_GlcNAc6P.png

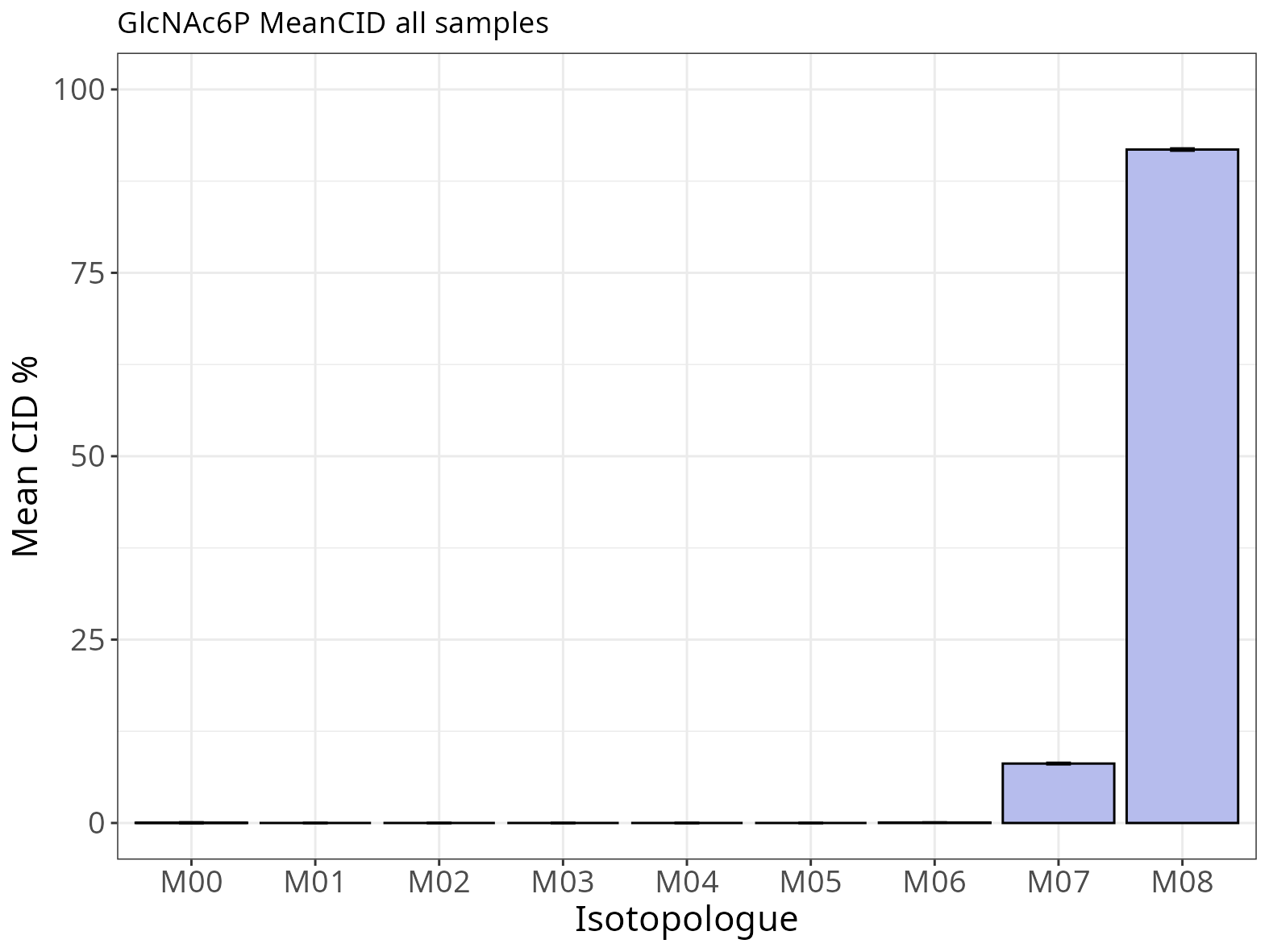

### CID_SCP_Glycerol3P.png

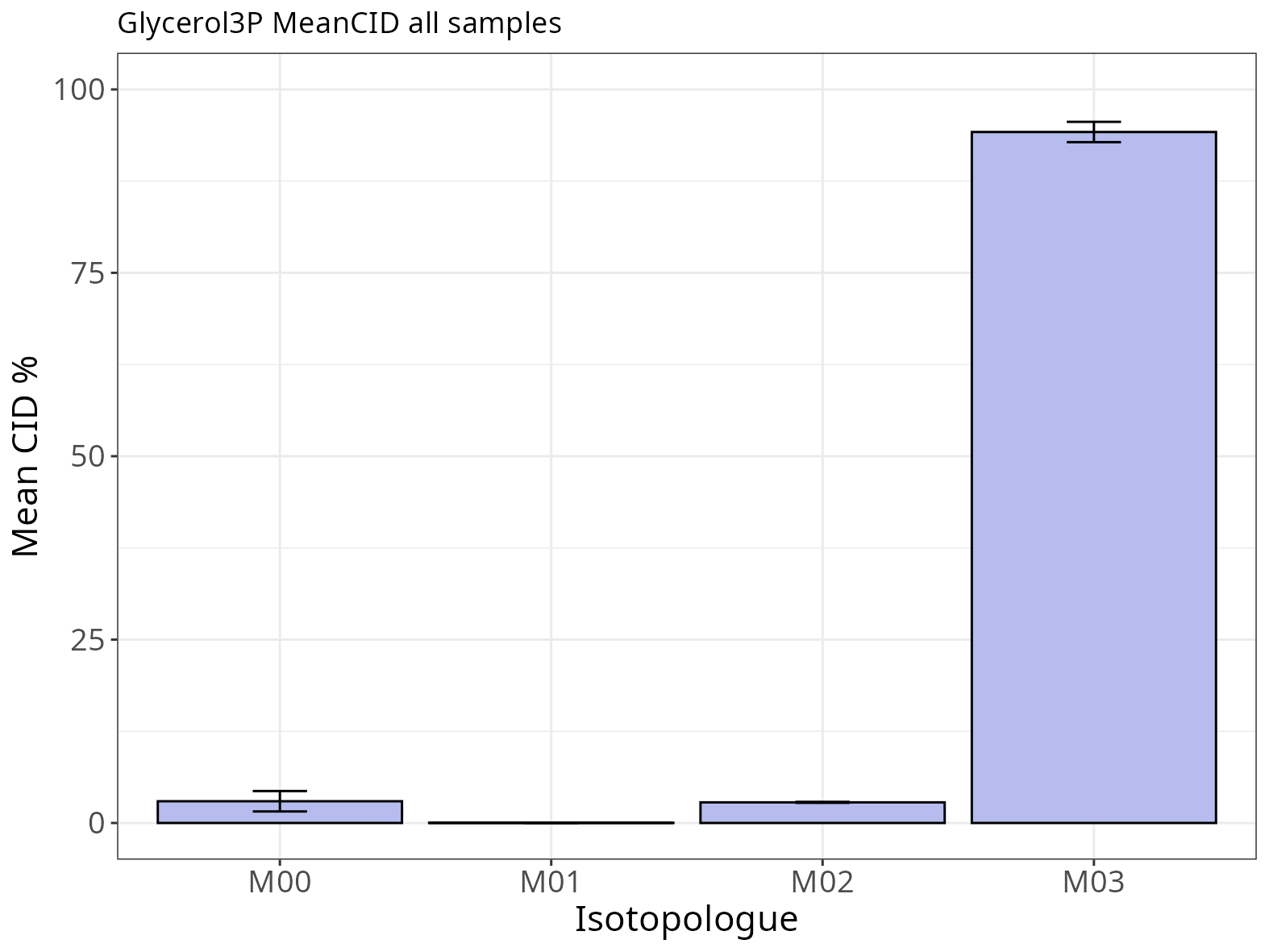

### CID_SCP_Man6P.png

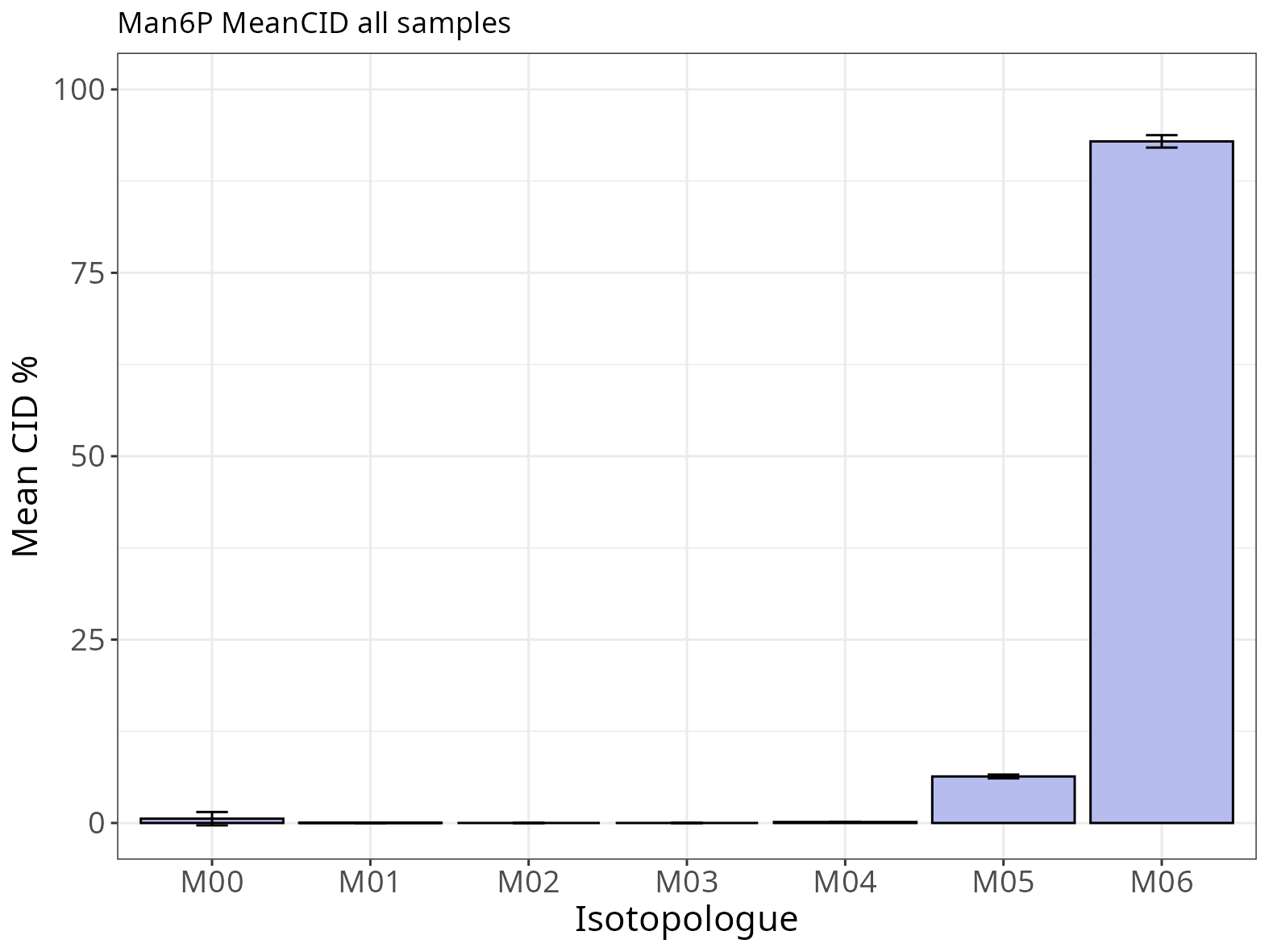

### CID_SCP_Pent5P.png

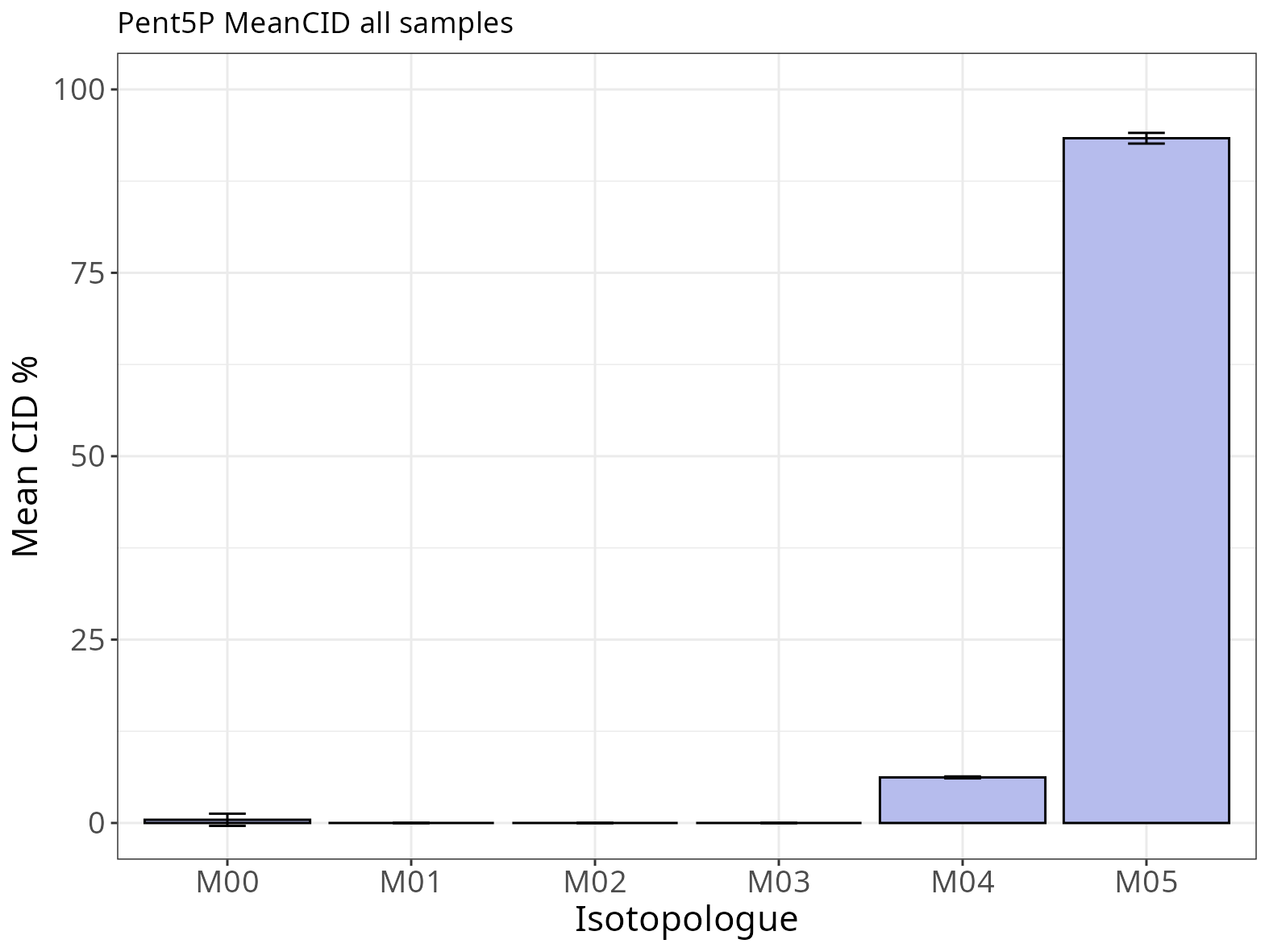

### CID_SCP_PEP.png

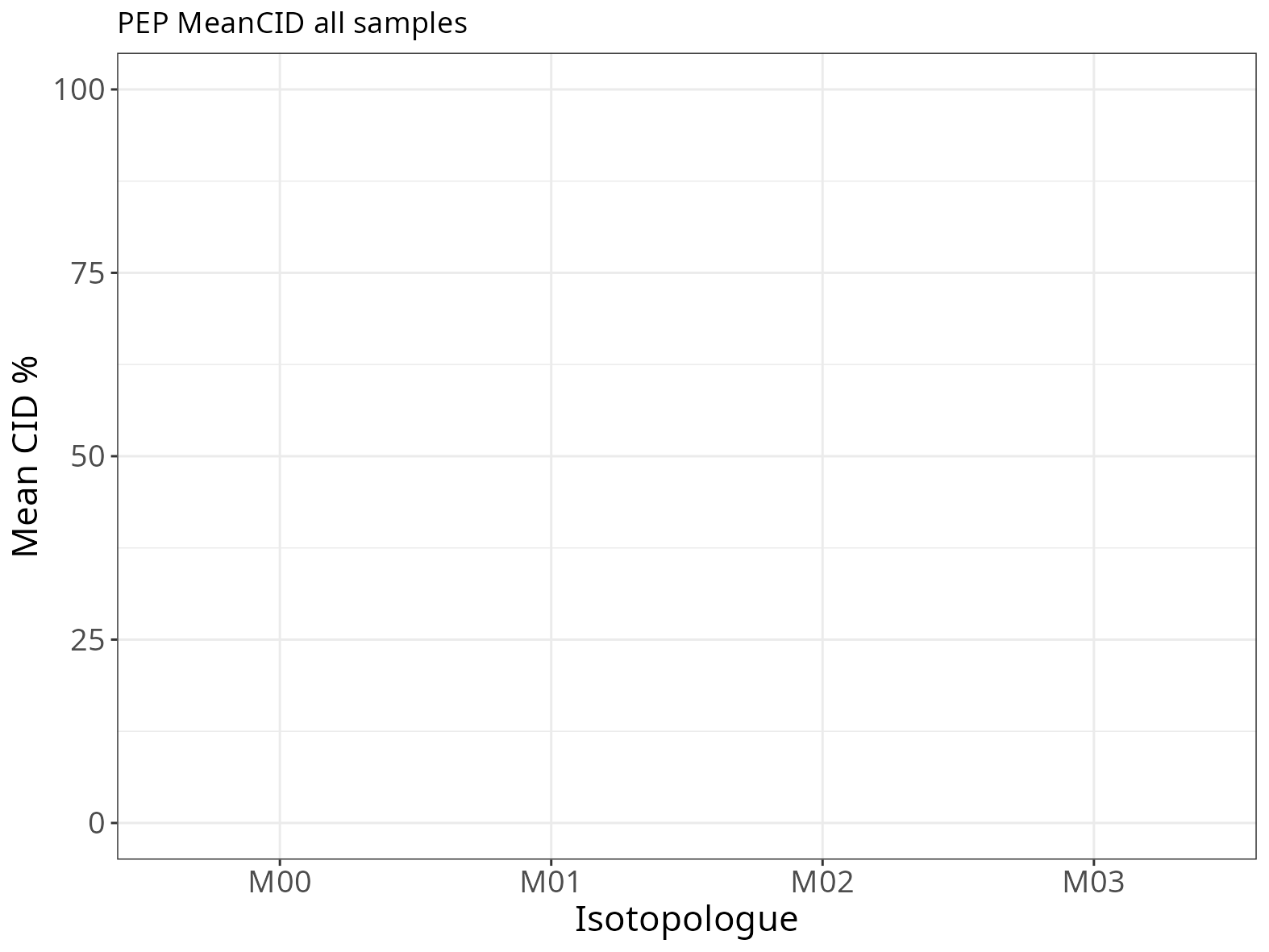

### CID_SCP_PSer.png

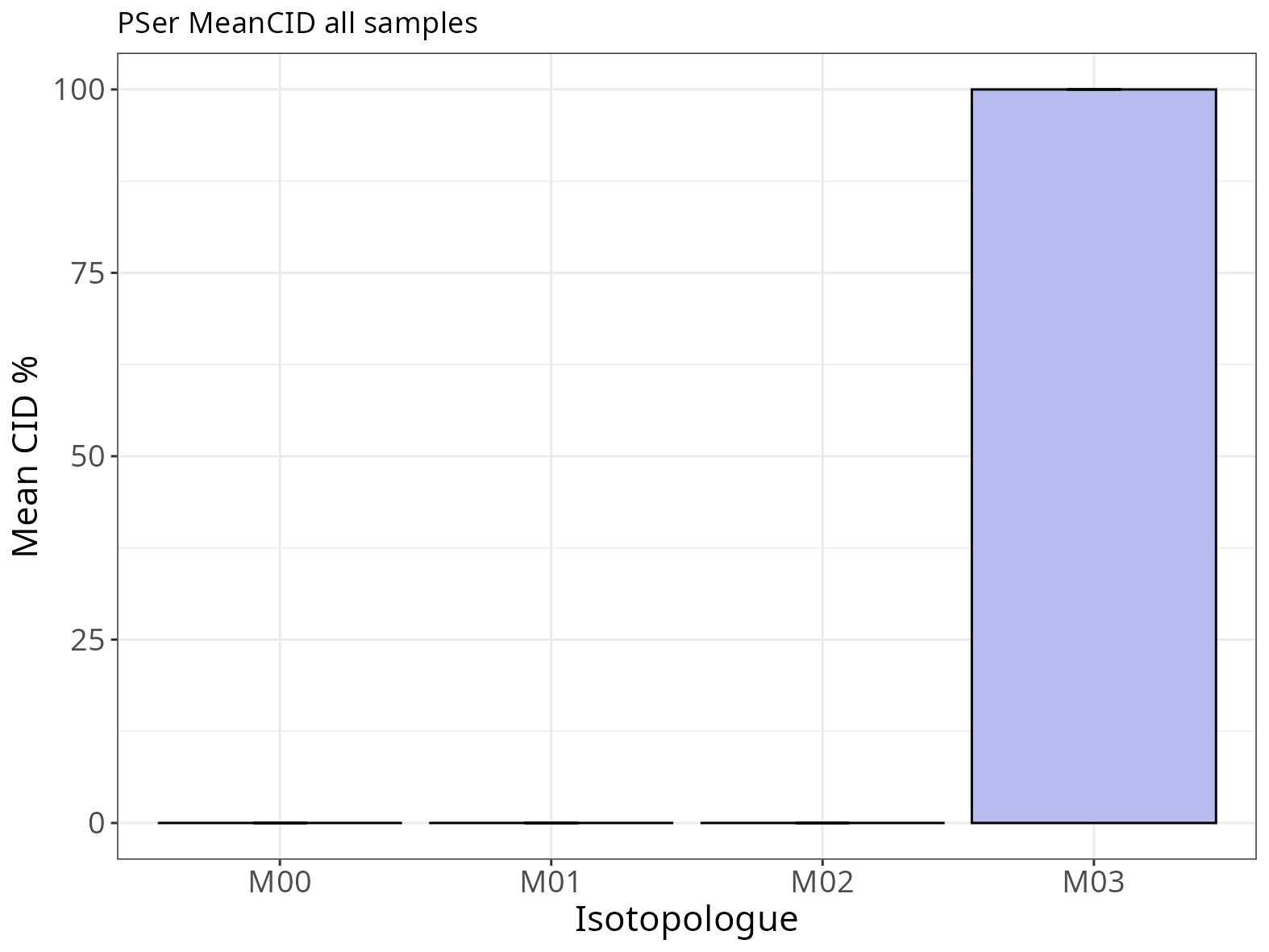

### CID_SCP_Rib1P.png

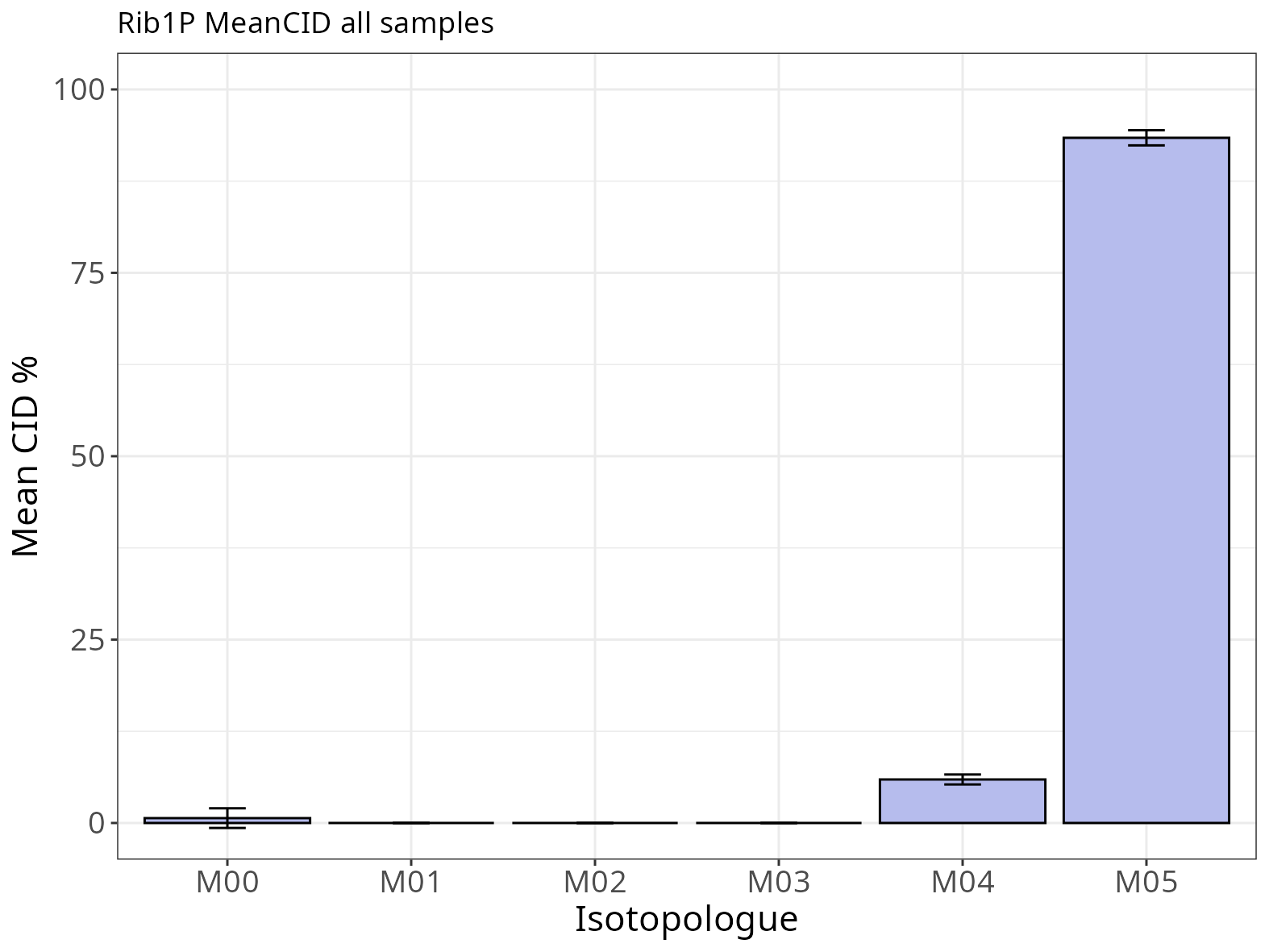

### CID_SCP_Sed7P.png

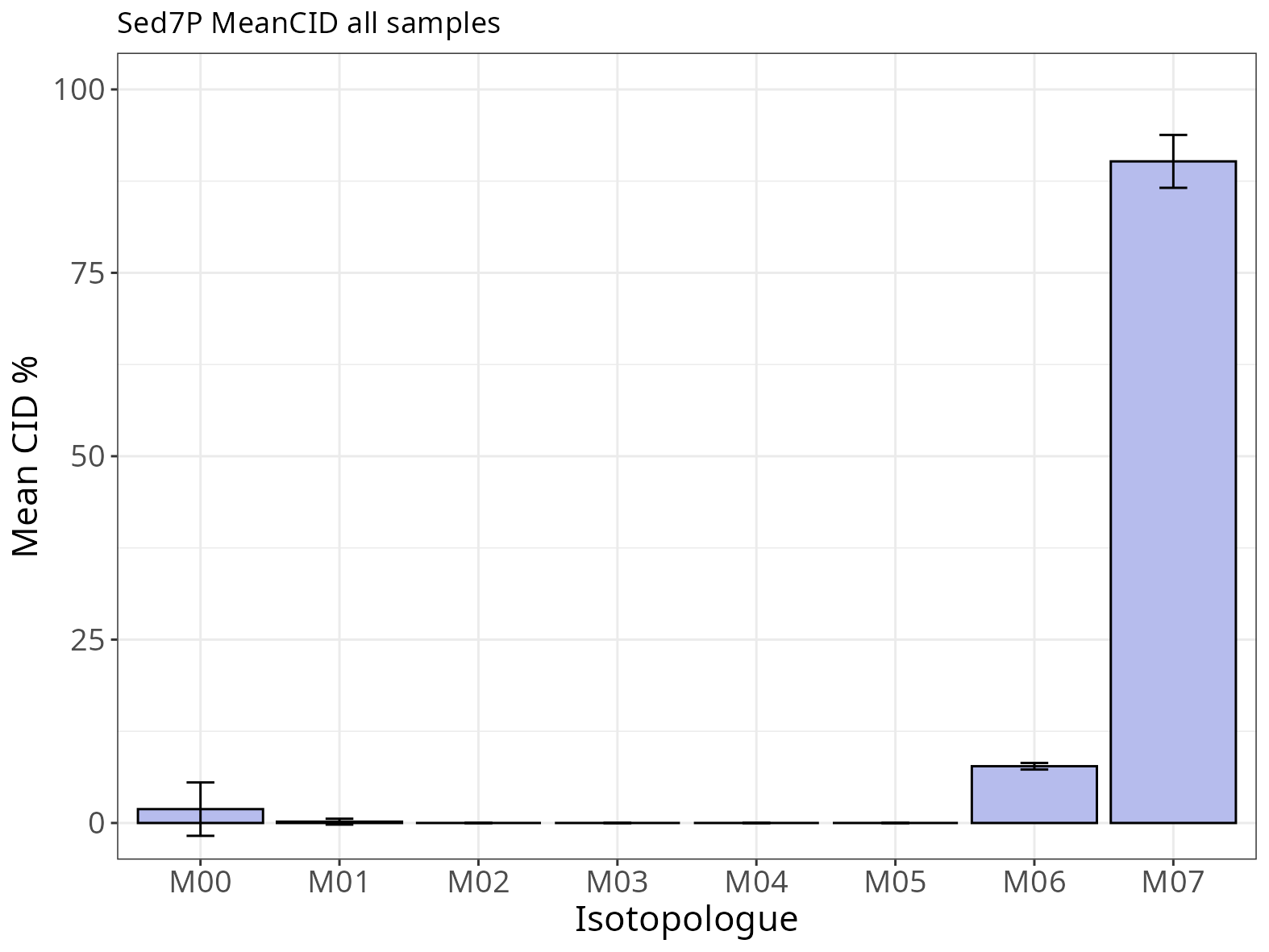

### CID_SCP_Shi3P.png

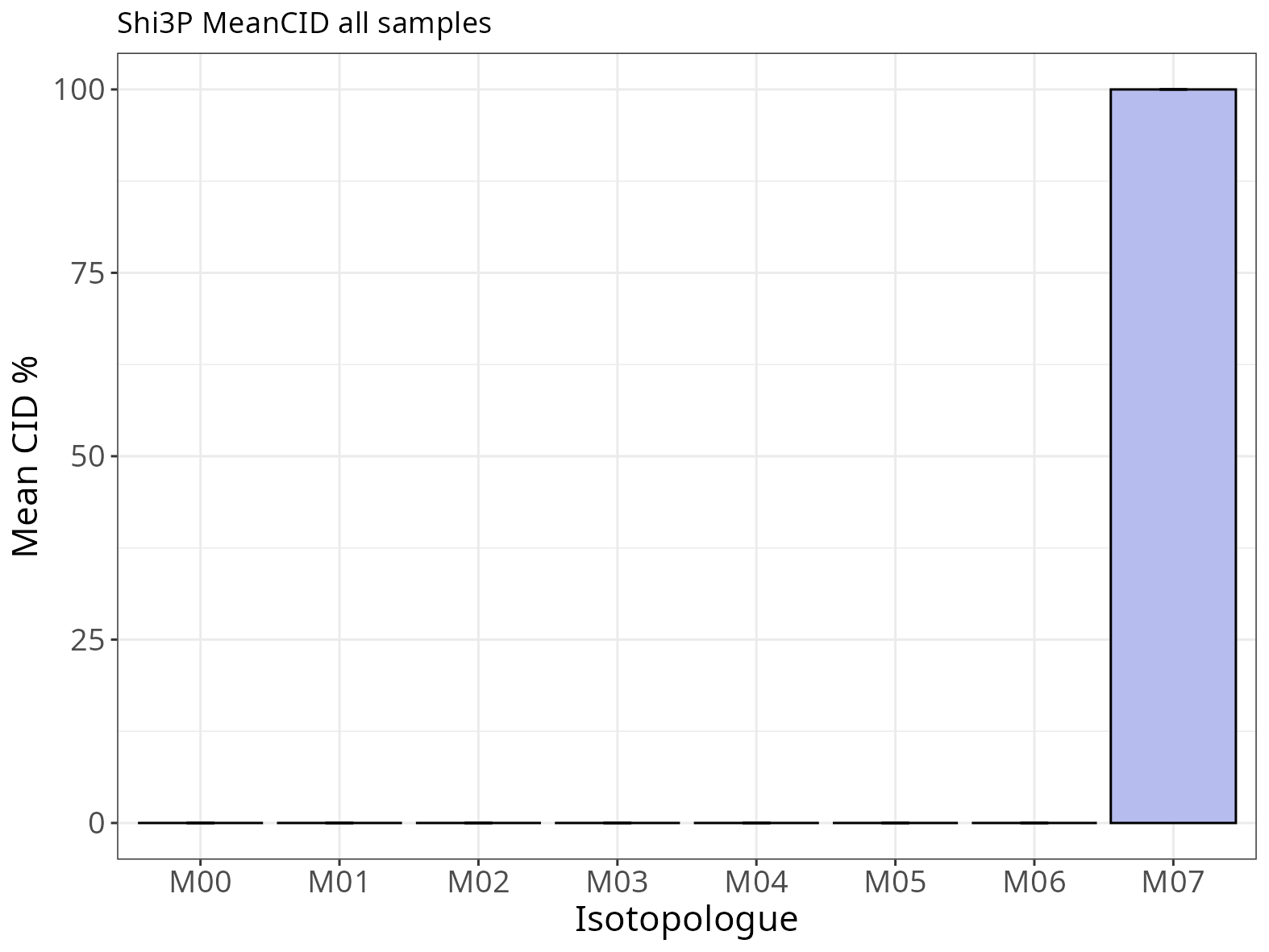

### CID_SN_ADP.png

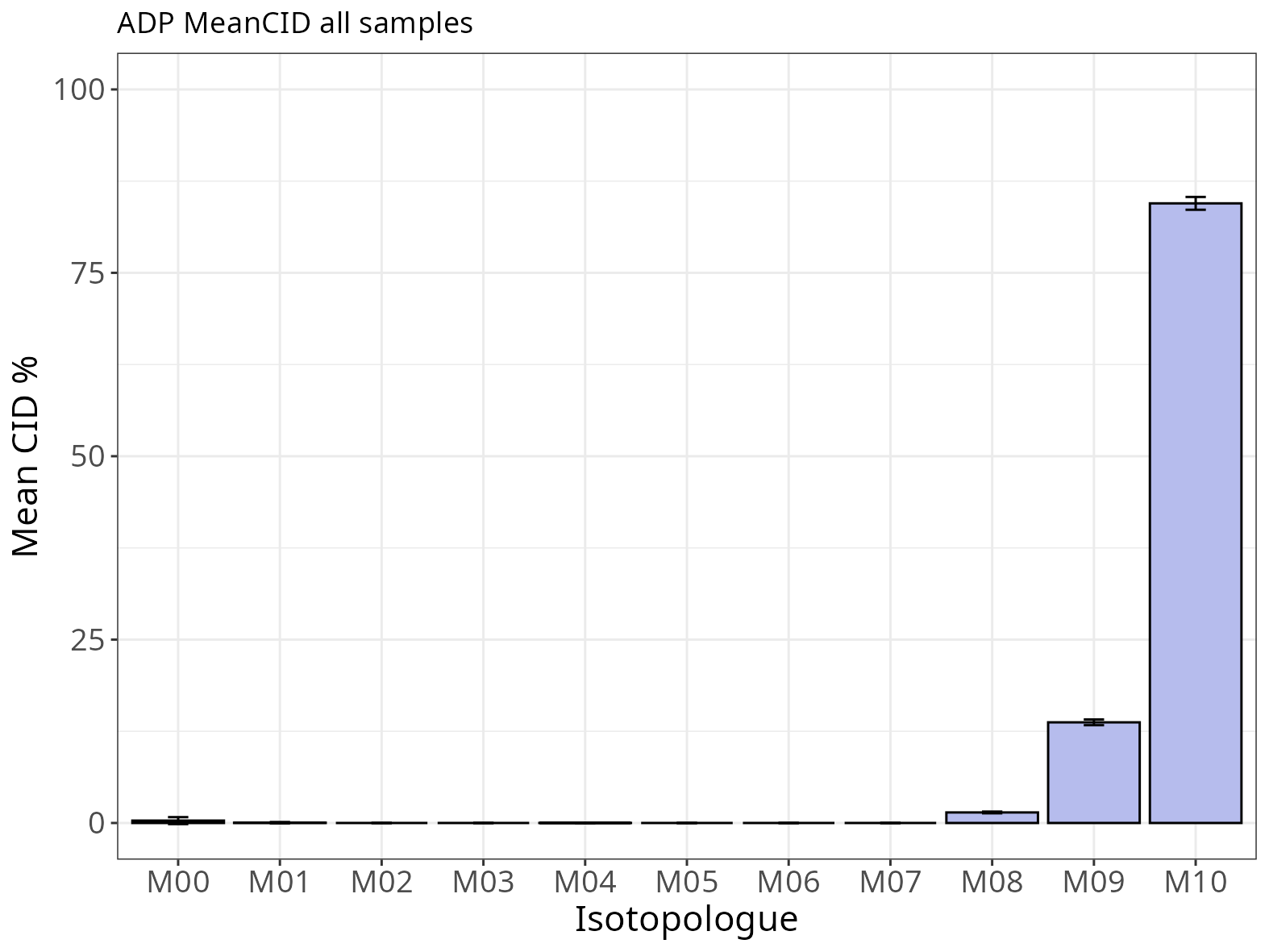

### CID_SN_AMP.png

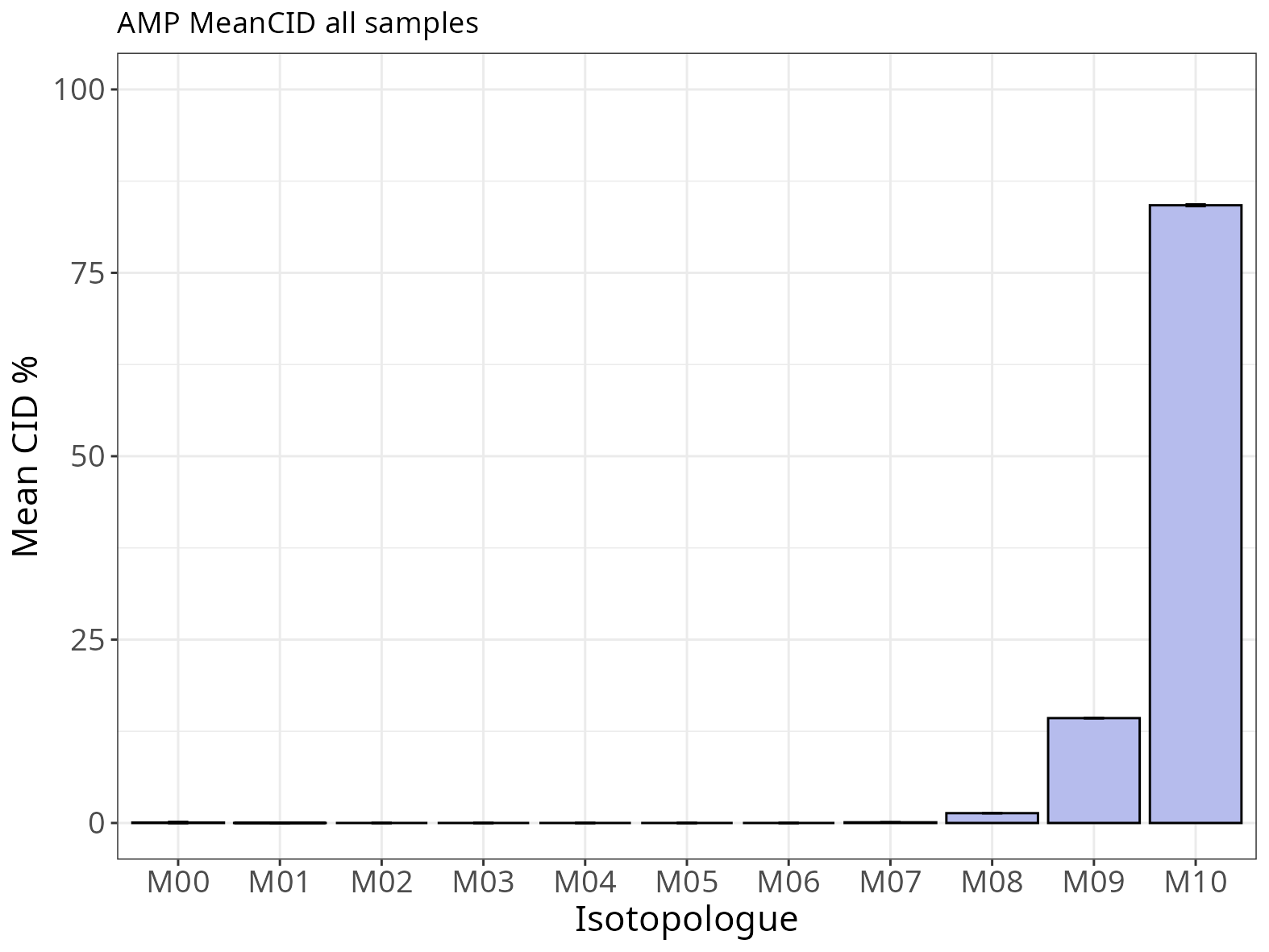

### CID_SN_ATP.png

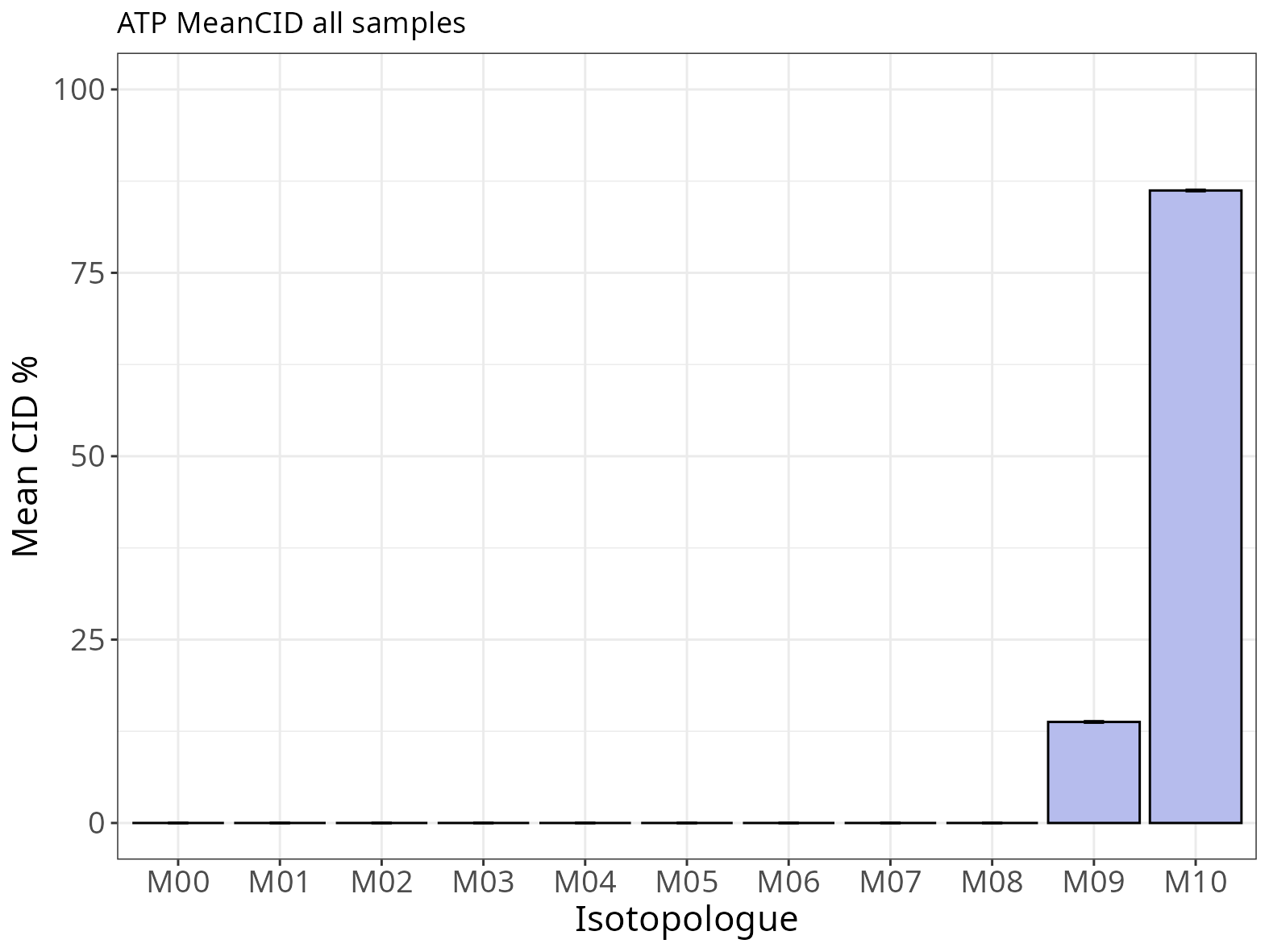

### CID_SN_cAMP.png

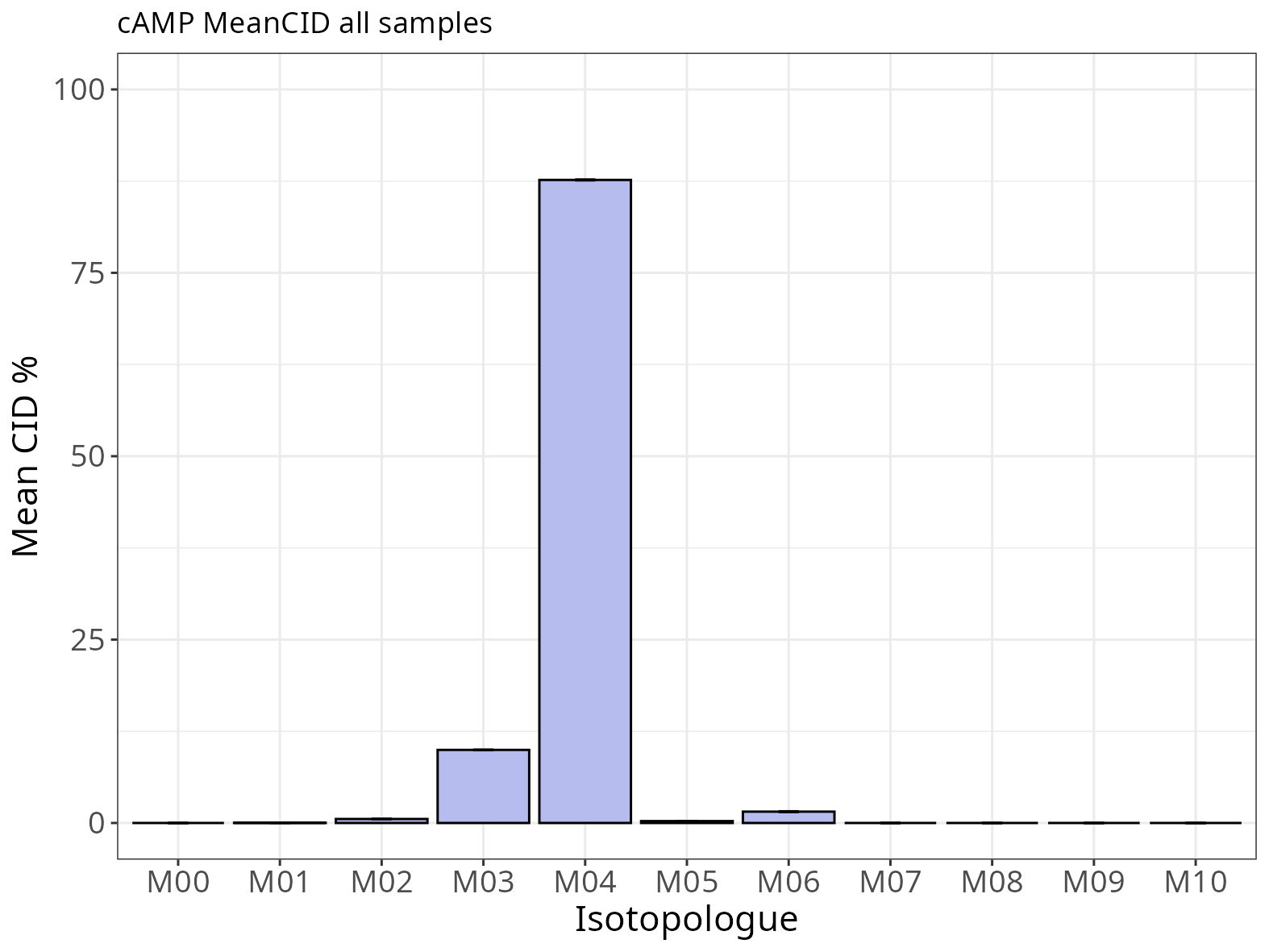

### CID_SN_CDP.png

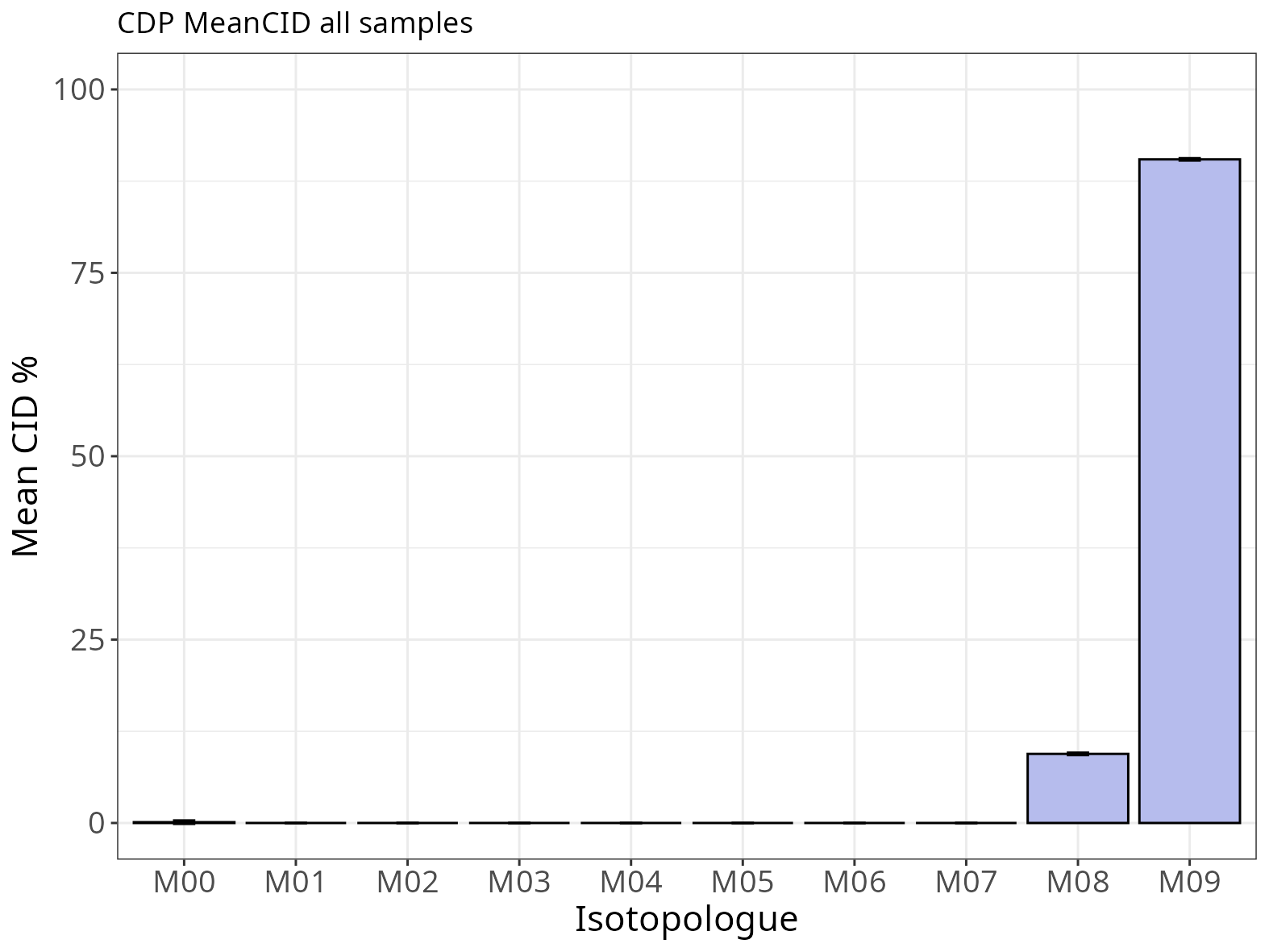

### CID_SN_cGMP.png

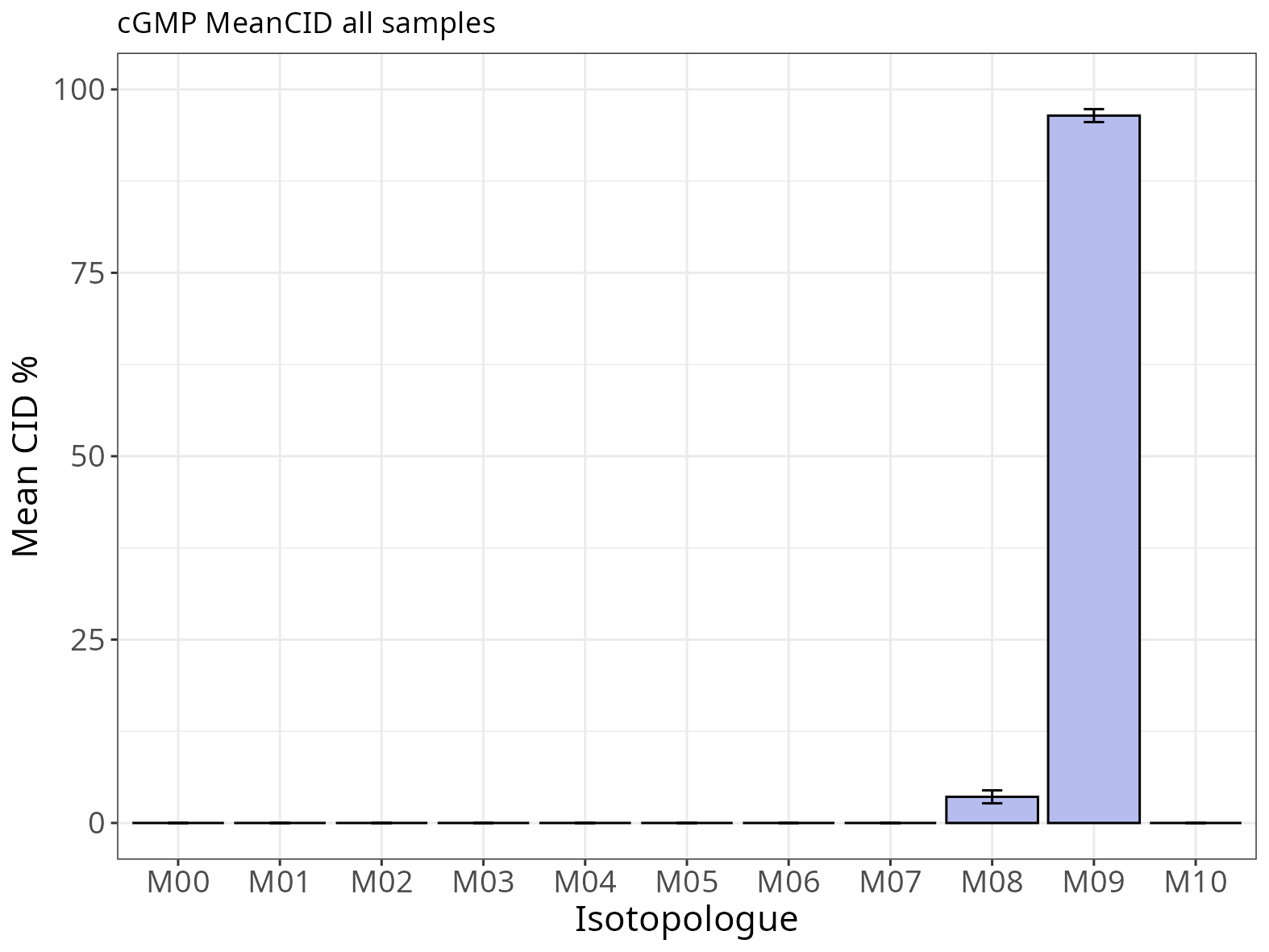

### CID_SN_CMP.png

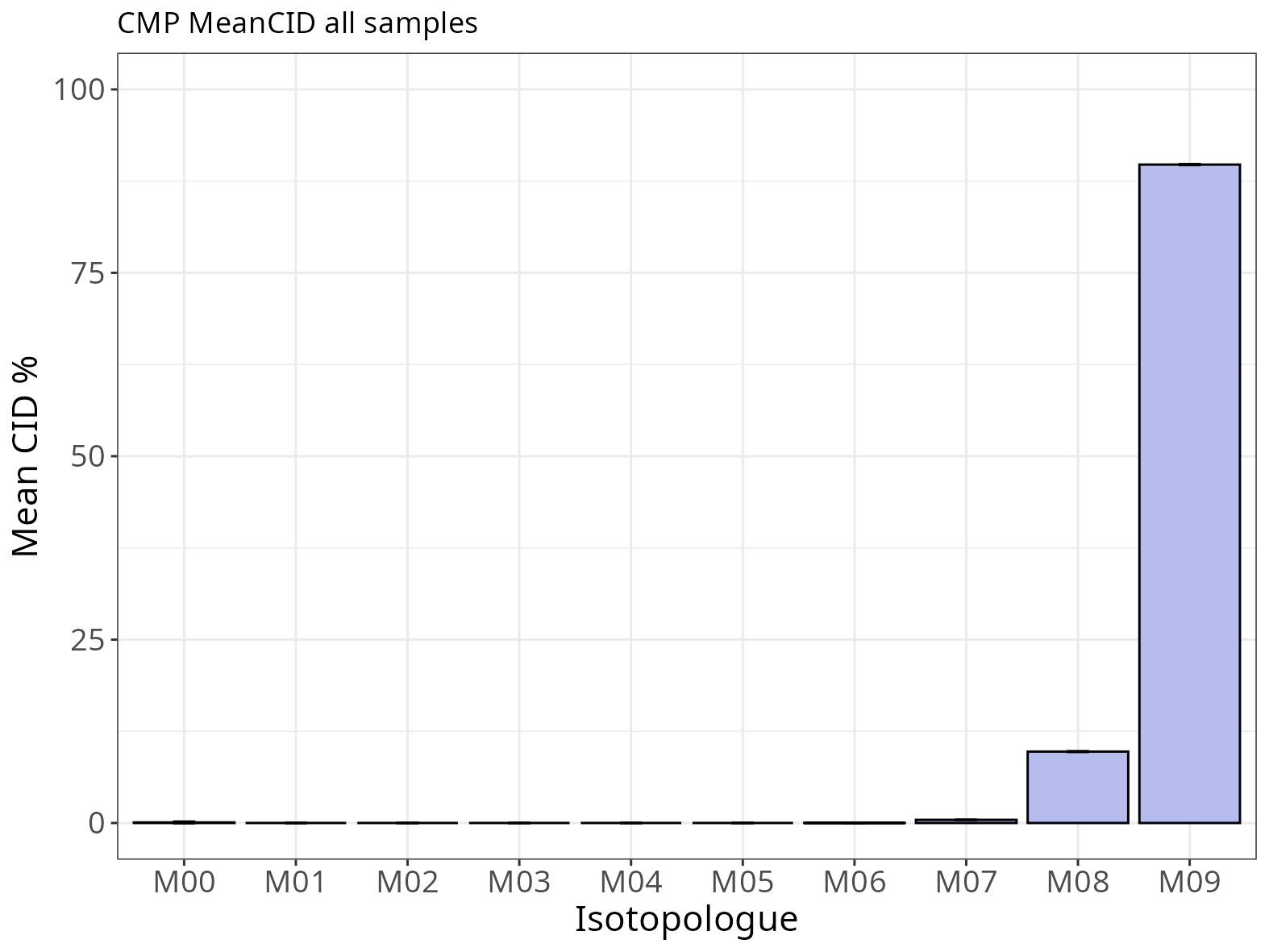

### CID_SN_CTP.png

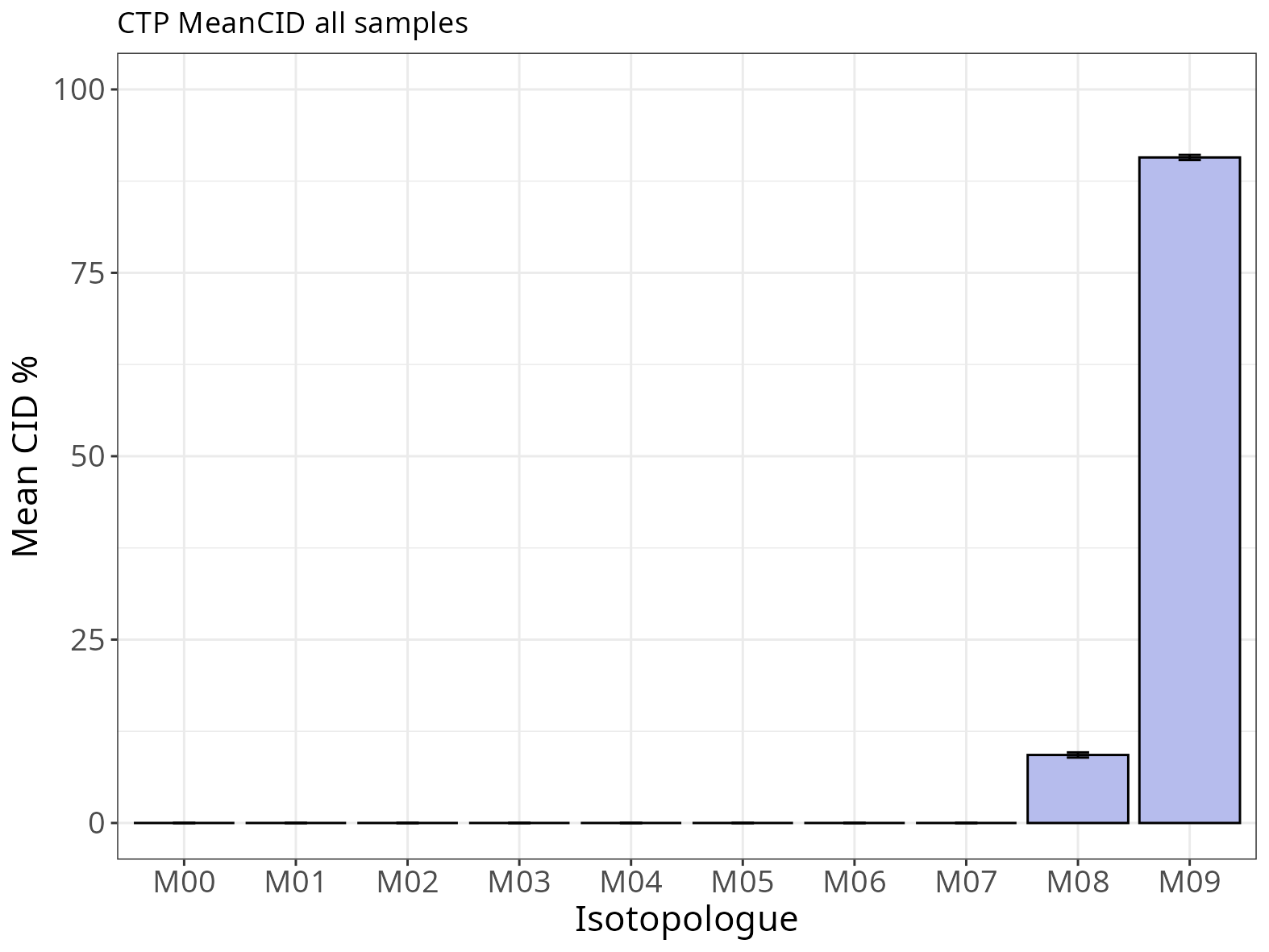

### CID_SN_dATP.png

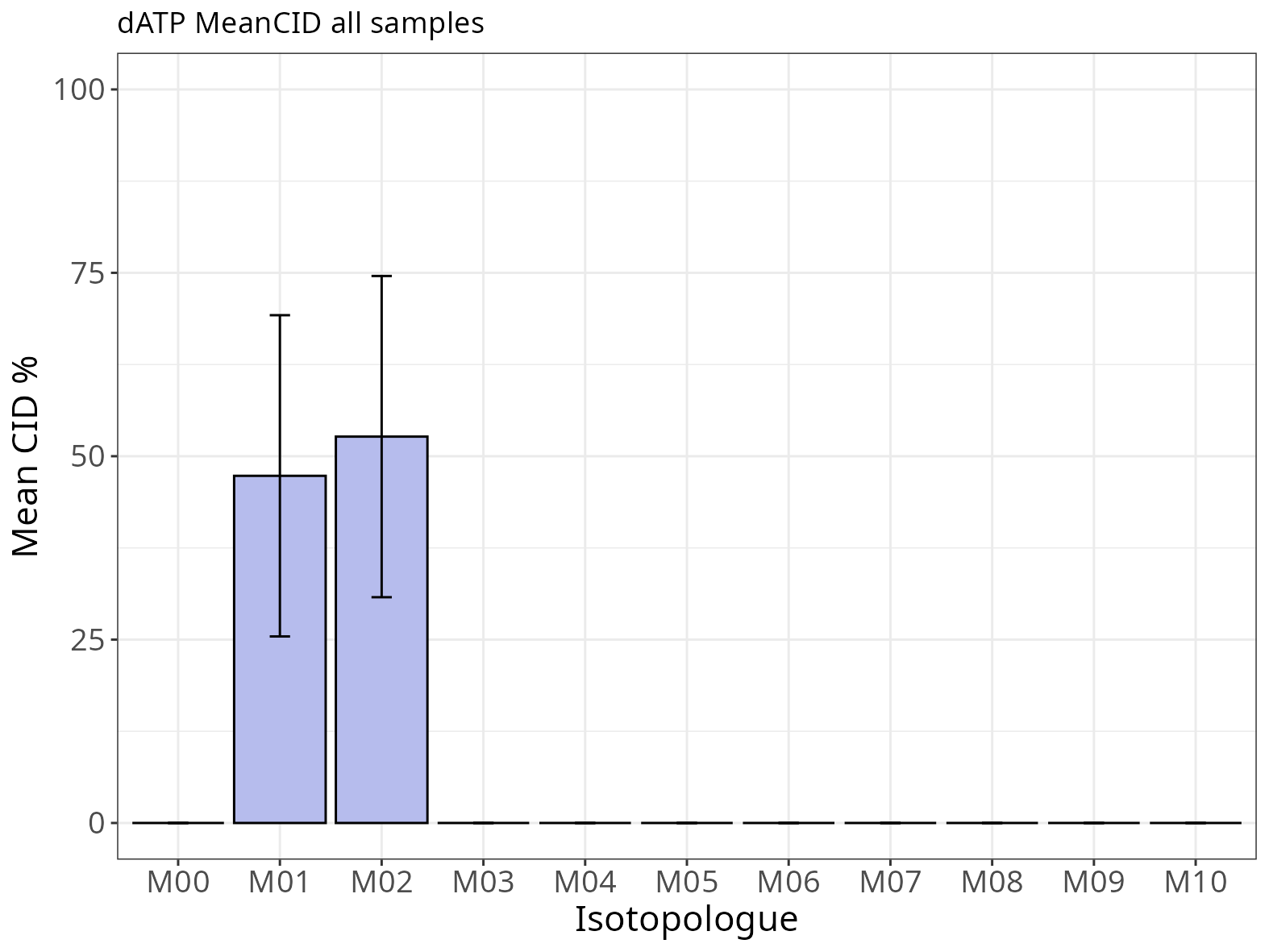

### CID_SN_GDP.png

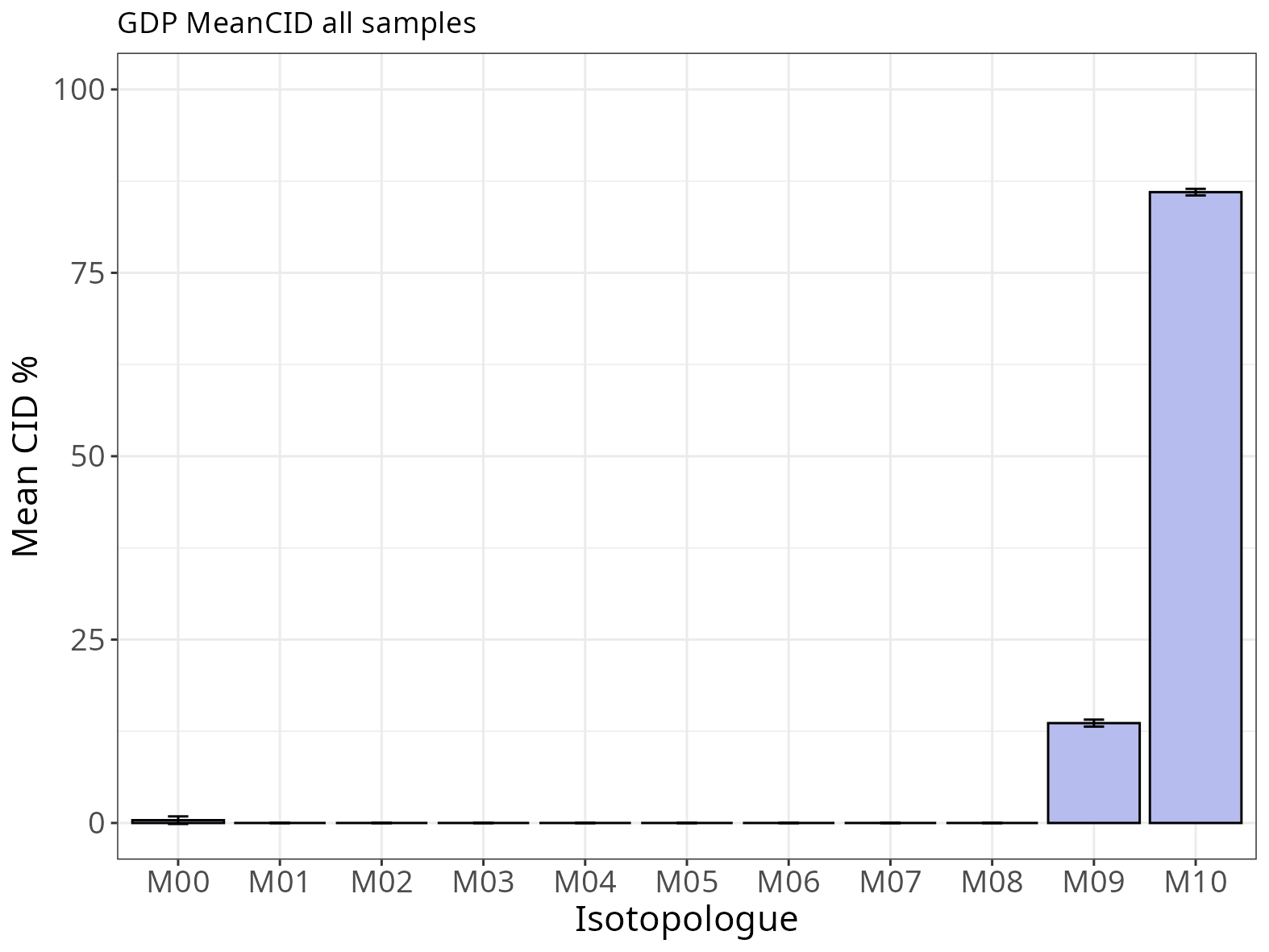

### CID_SN_GDPMan.png

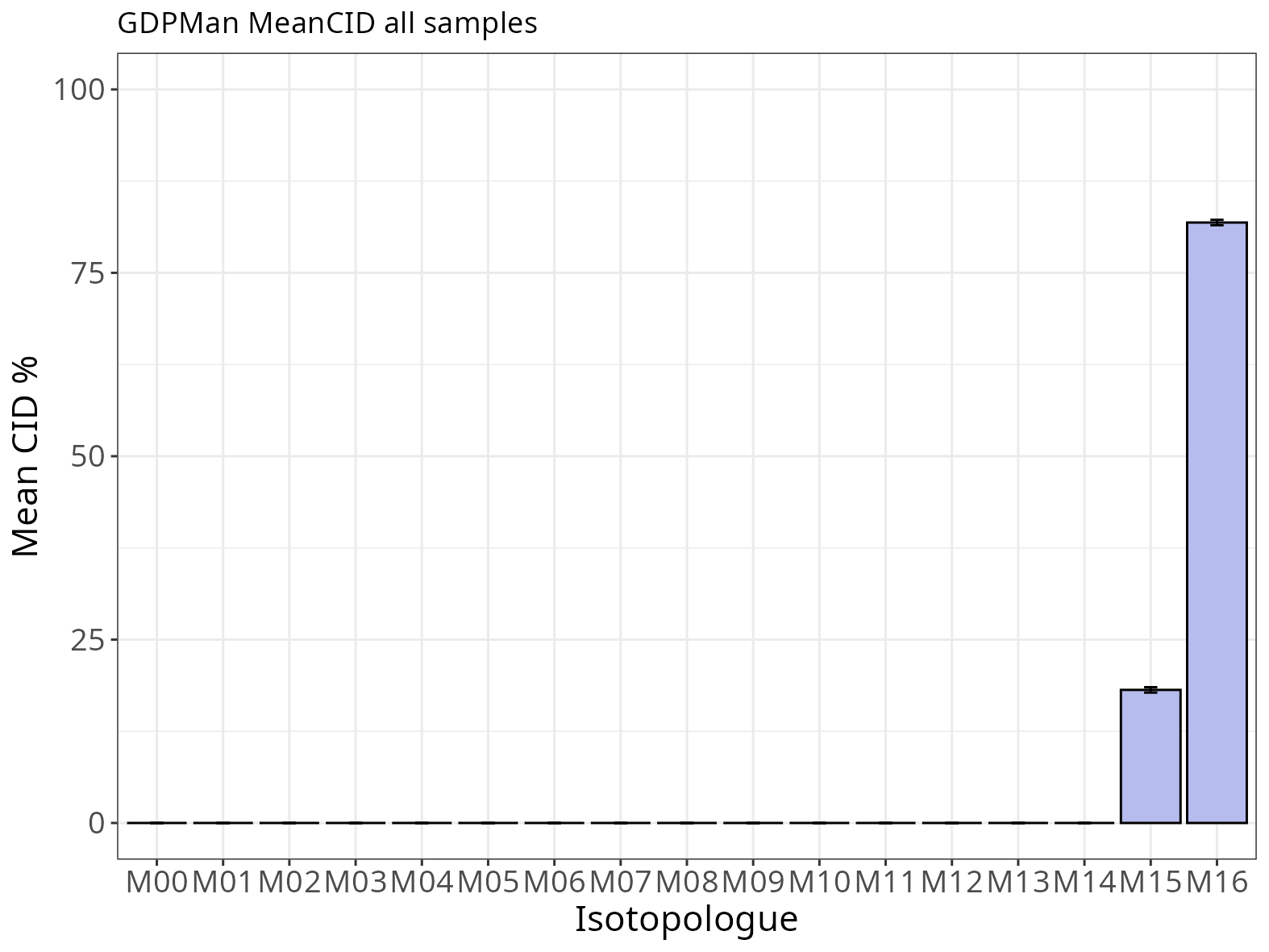

### CID_SN_GMP.png

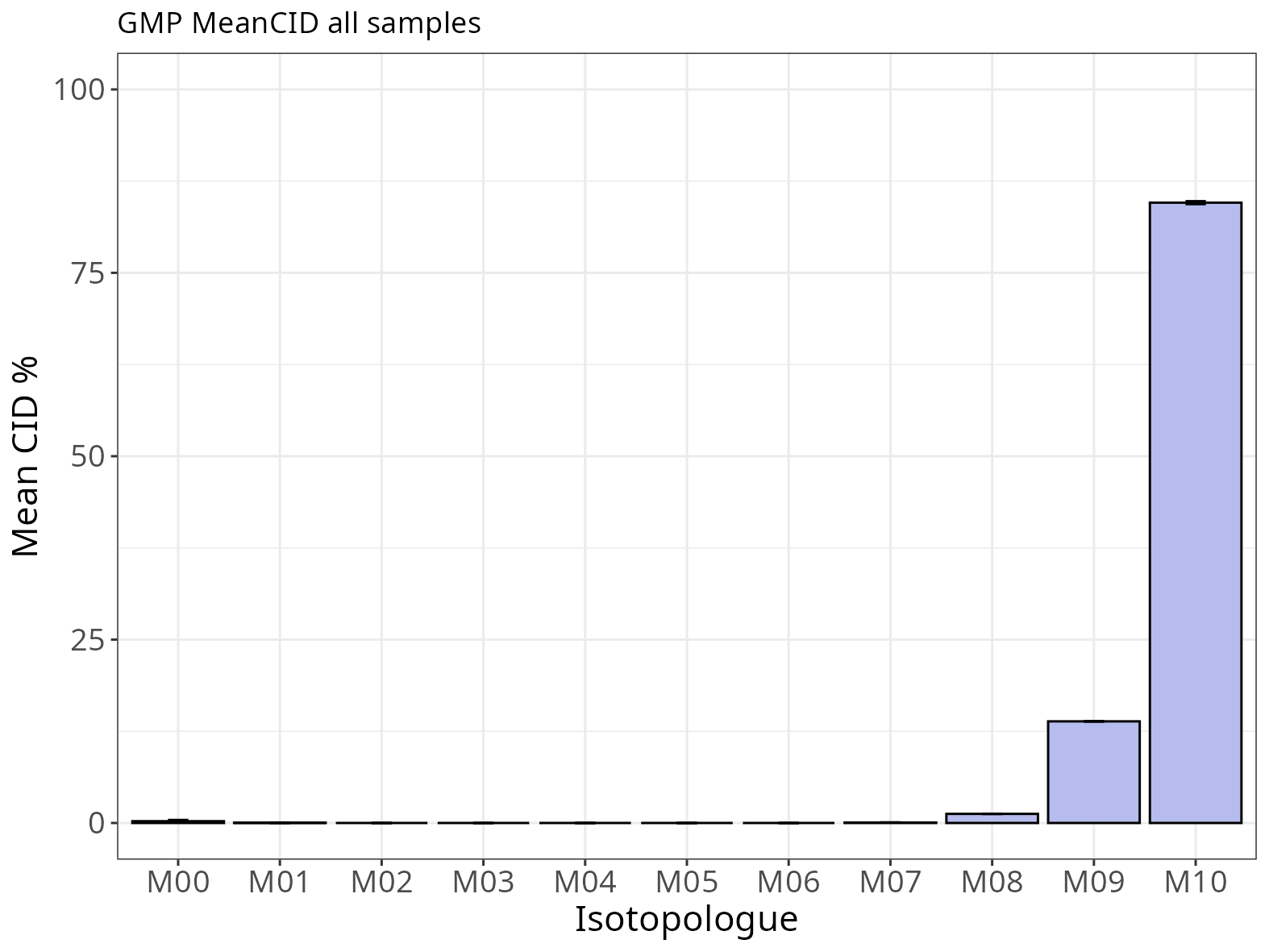

### CID_SN_GTP.png

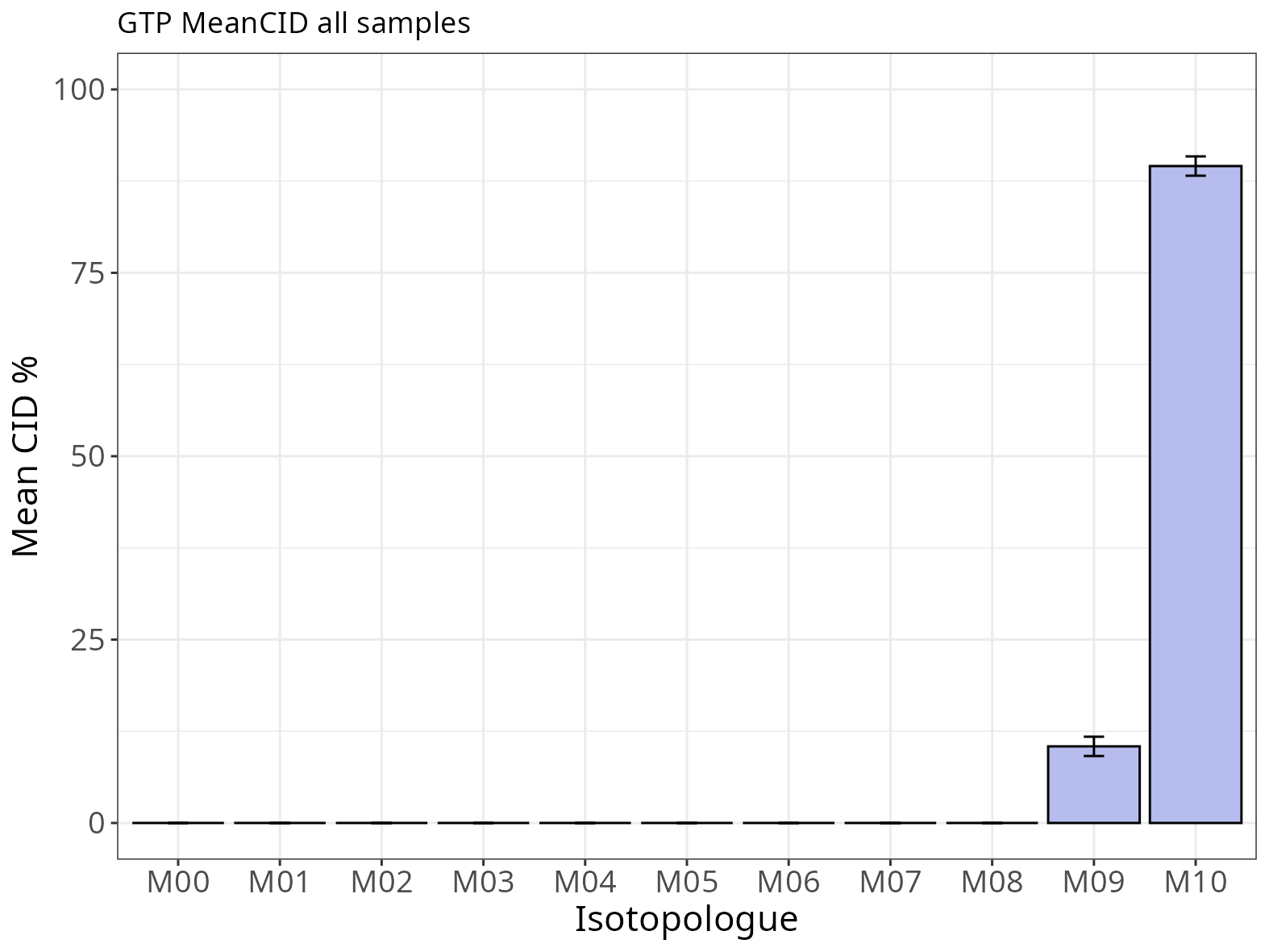

### CID_SN_IMP.png

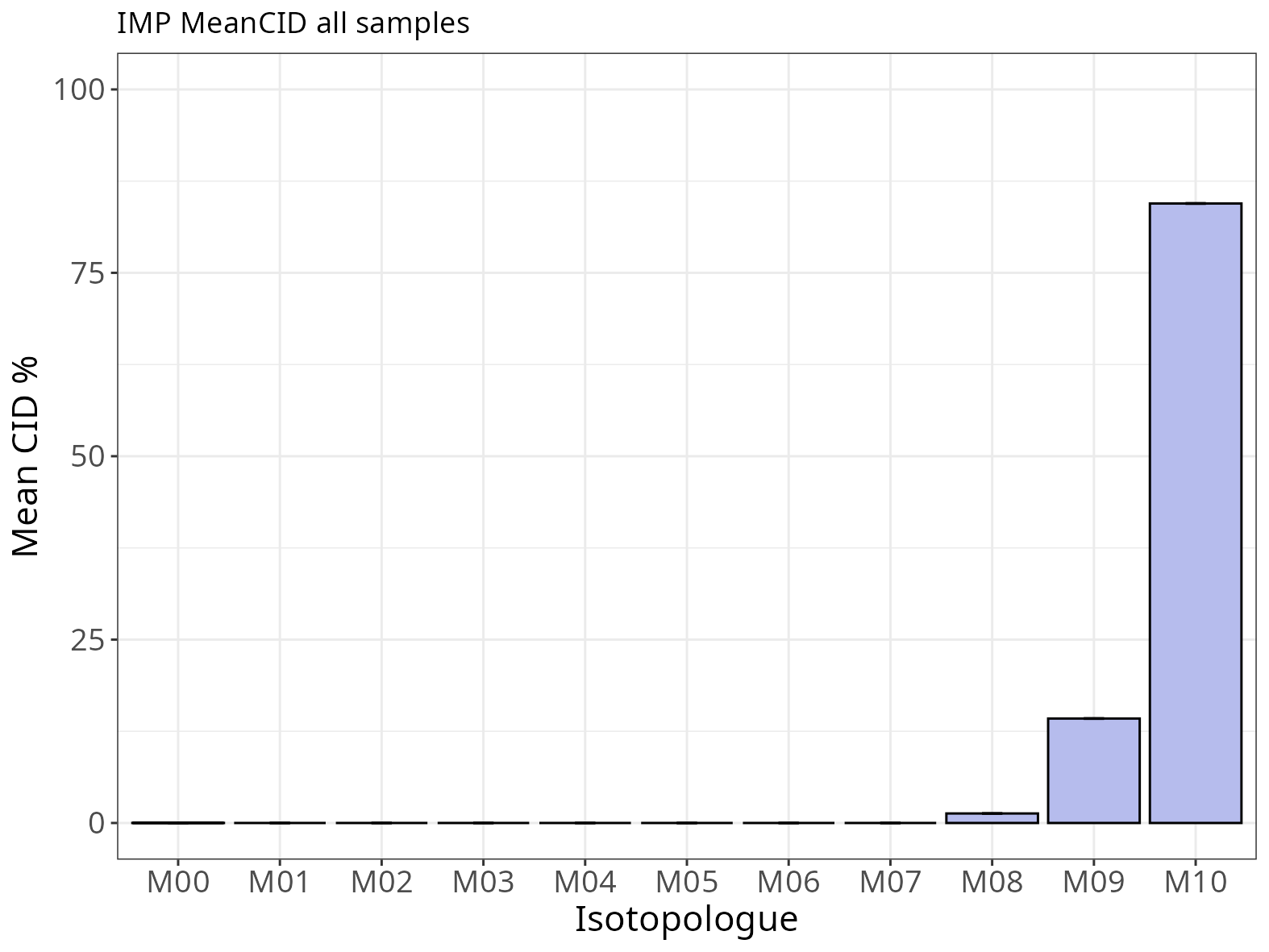

### CID_SN_UDP.png

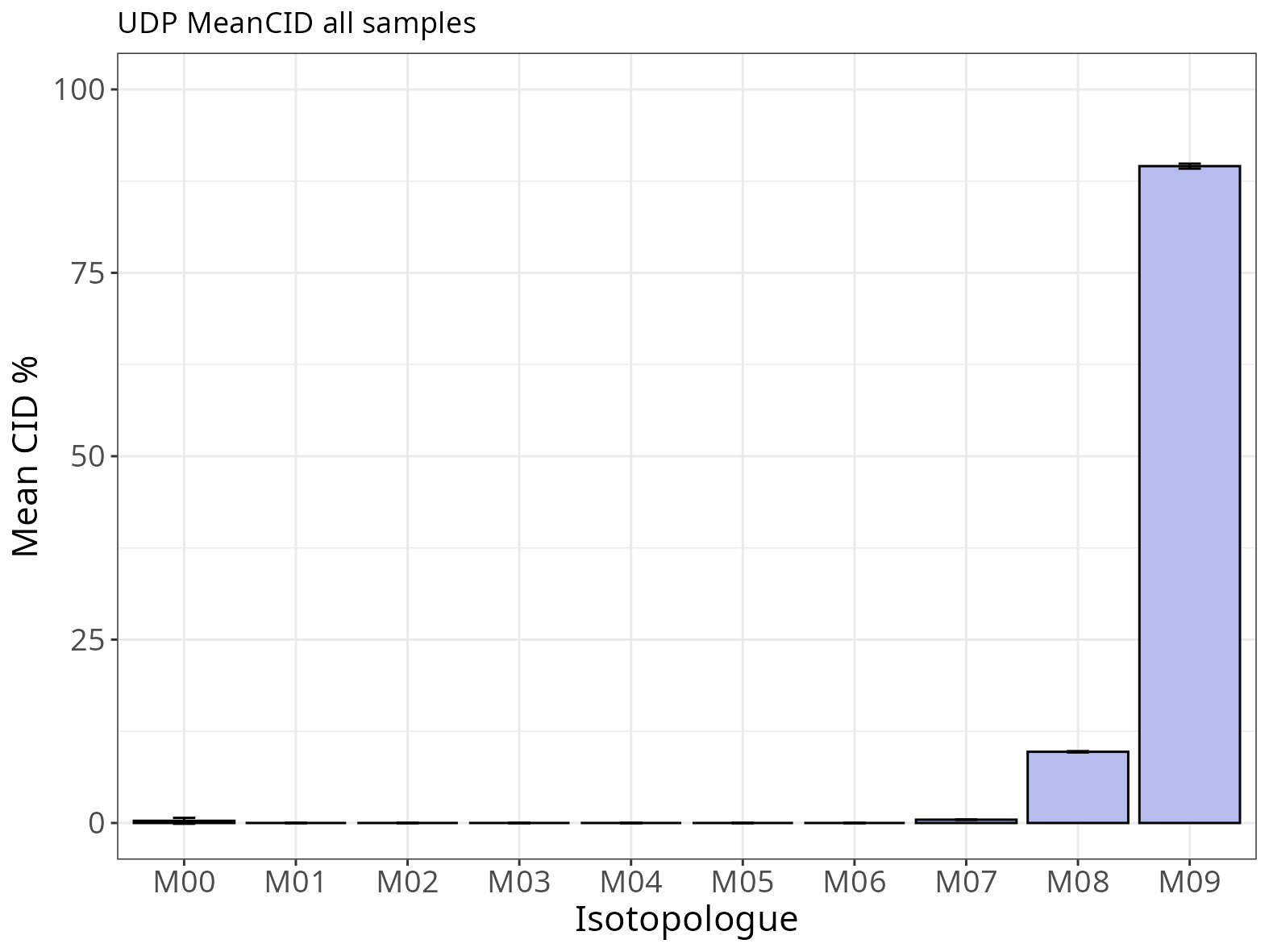

### CID_SN_UDPAcGlcN.png

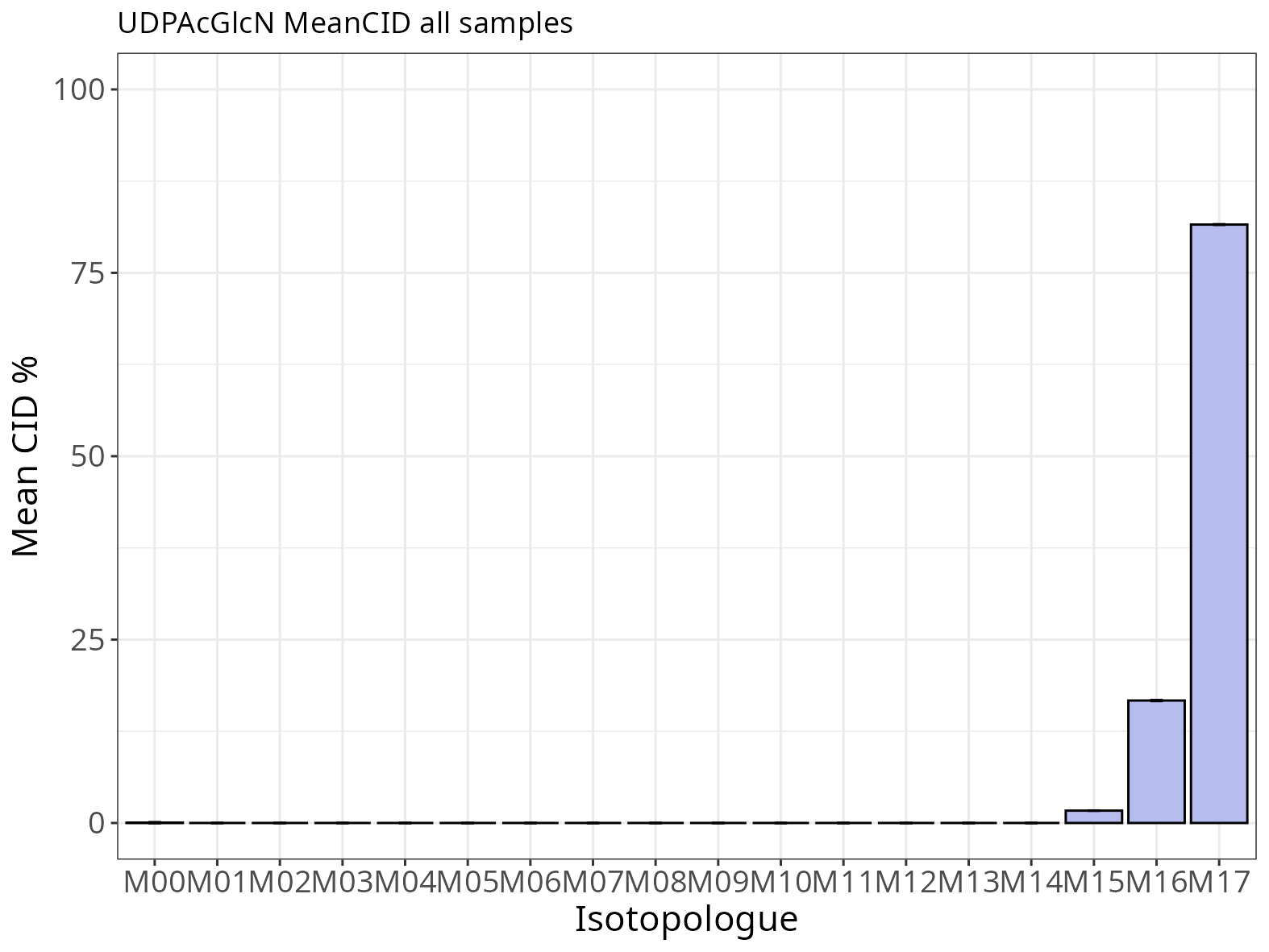

### CID_SN_UDPGlc.png

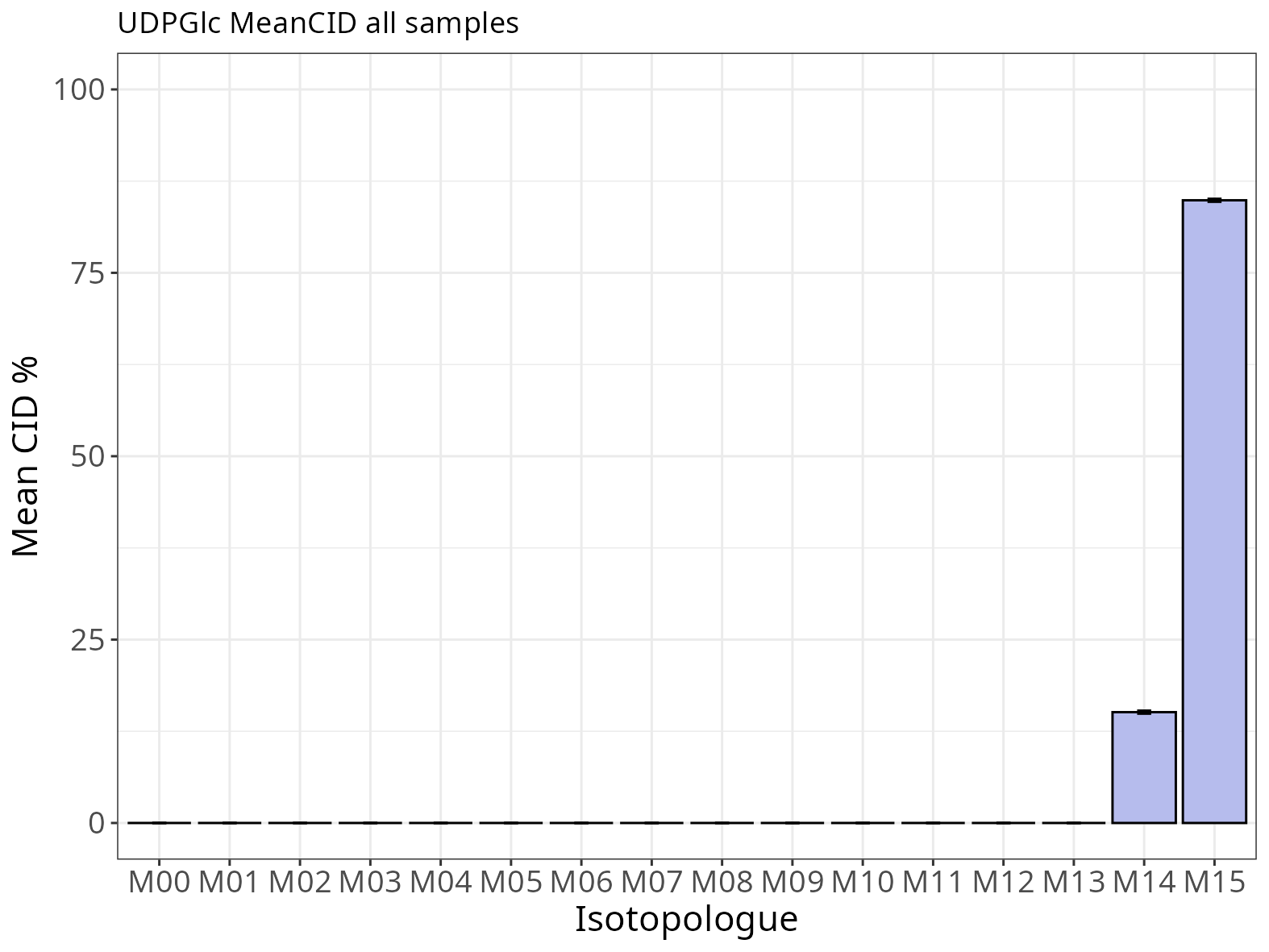

### CID_SN_UMP.png

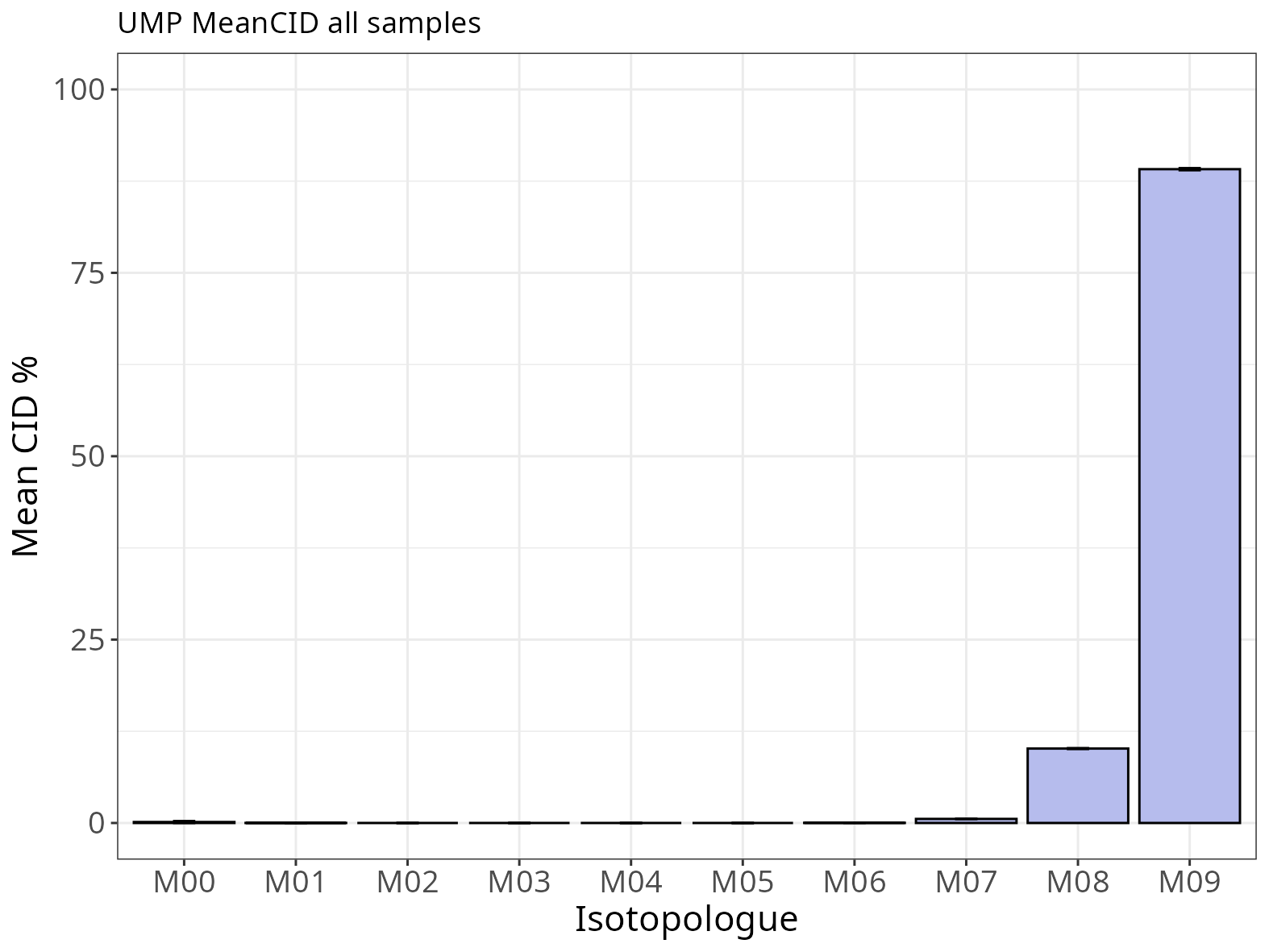

### CID_SN_Uridine.png

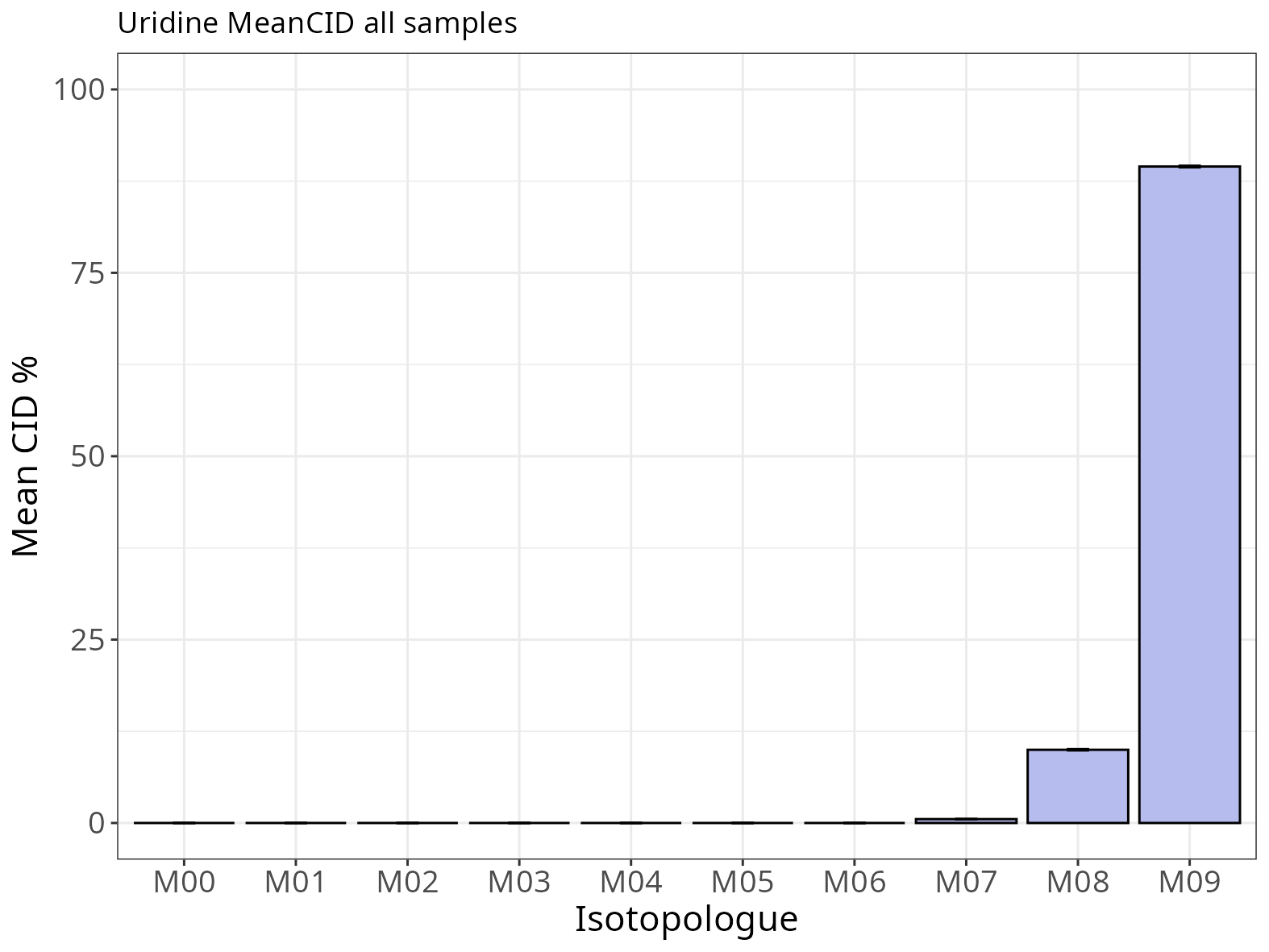

### CID_SN_UTP.png

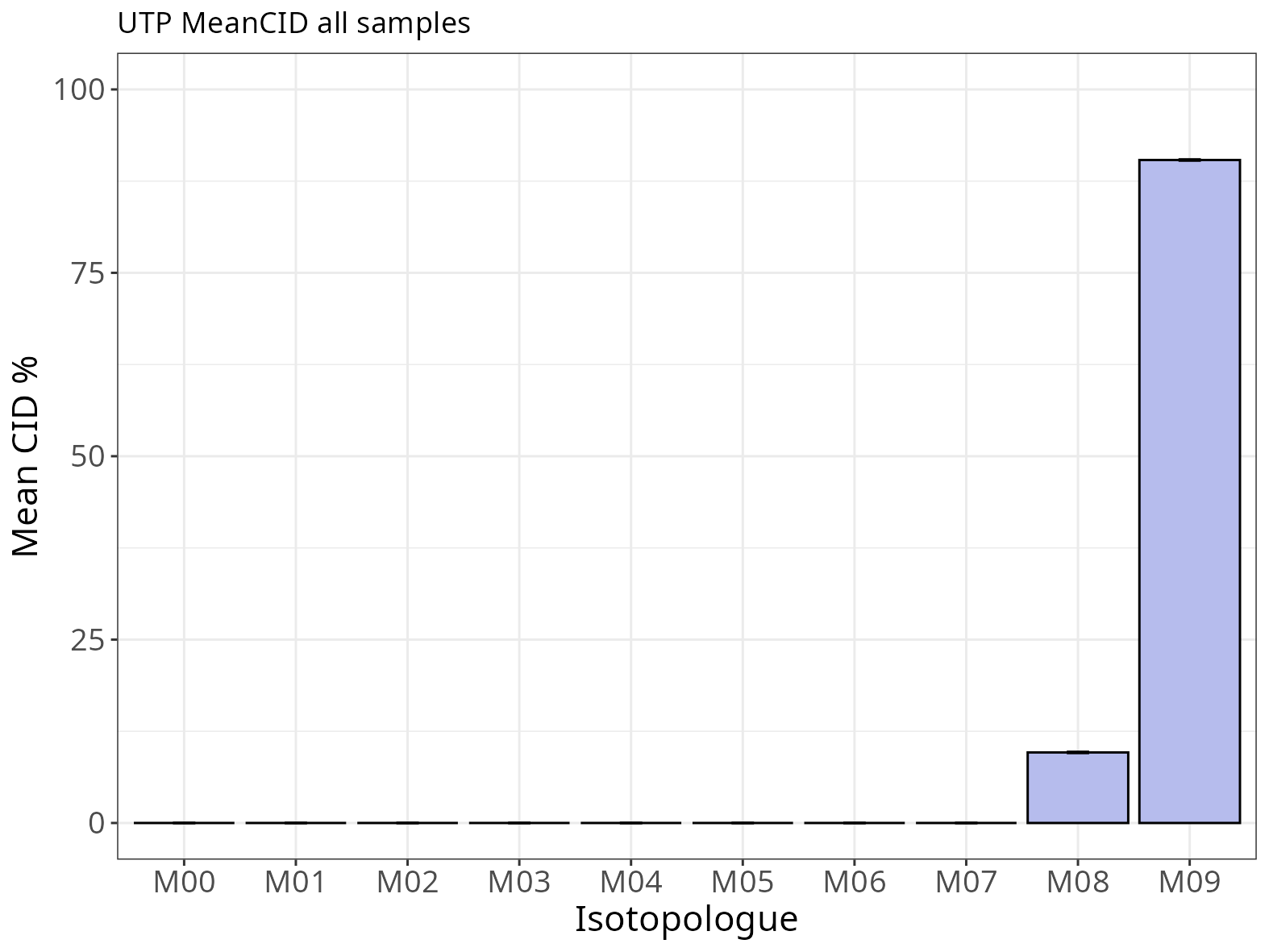
