## Supplementary figures and images for "ISpickR: A Shiny-based tool for characterizing and selecting Isotopically Labelled Internal Standards for mass-spectrometry-driven metabolomic quantification"

### AREA_AA_Ala.png

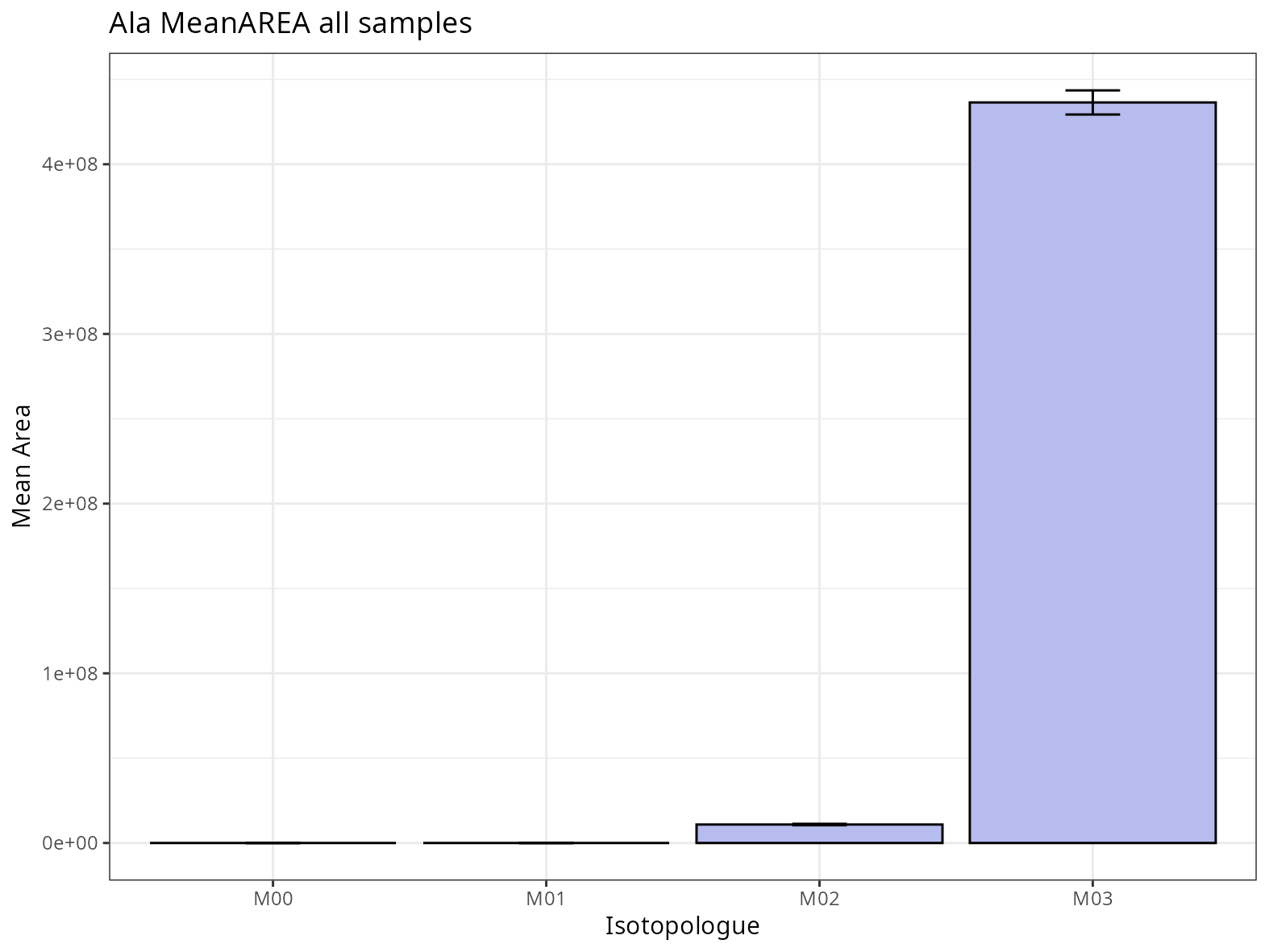

### AREA_AA_Arg.png

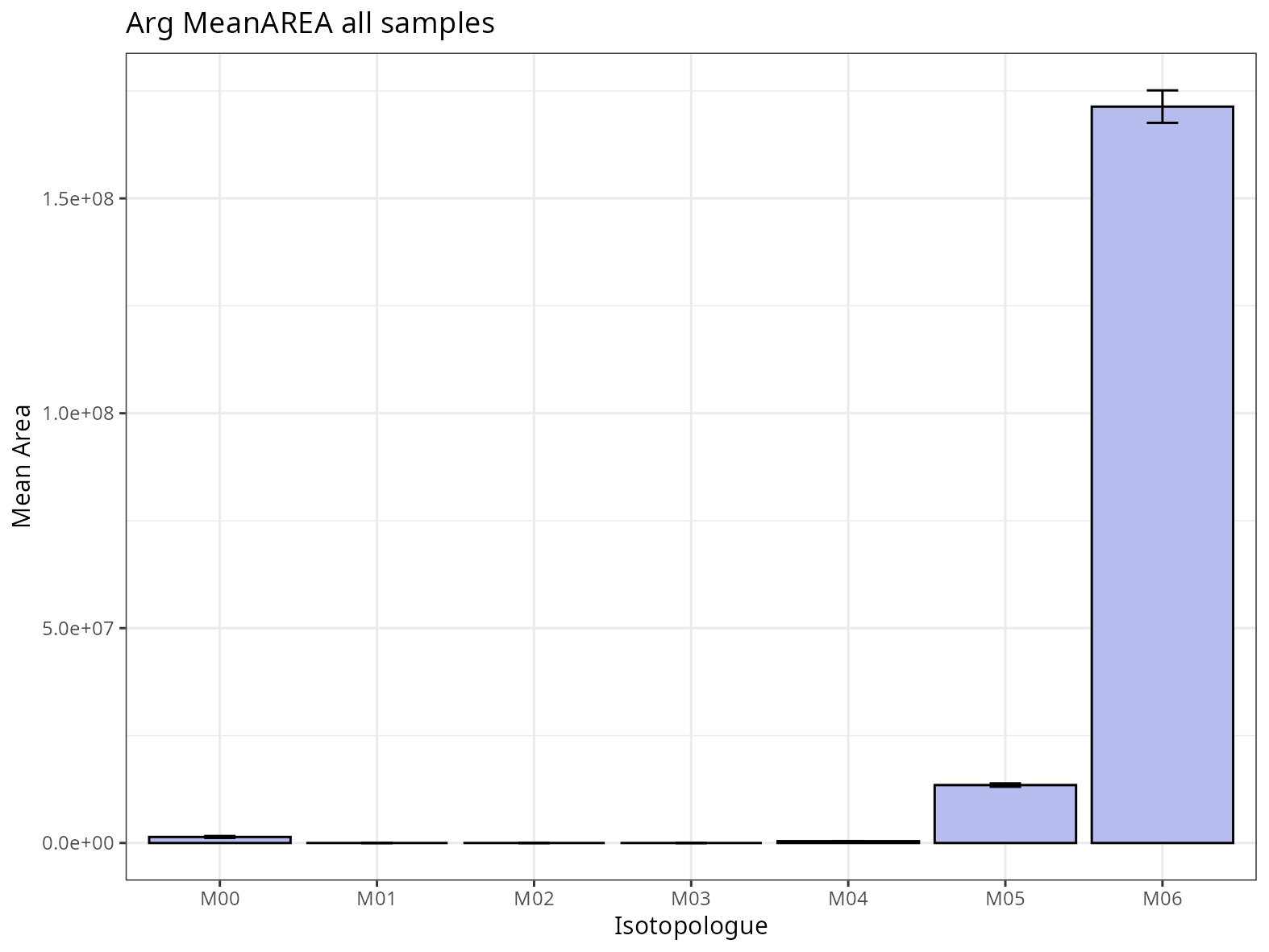

### AREA_AA_Asn.png

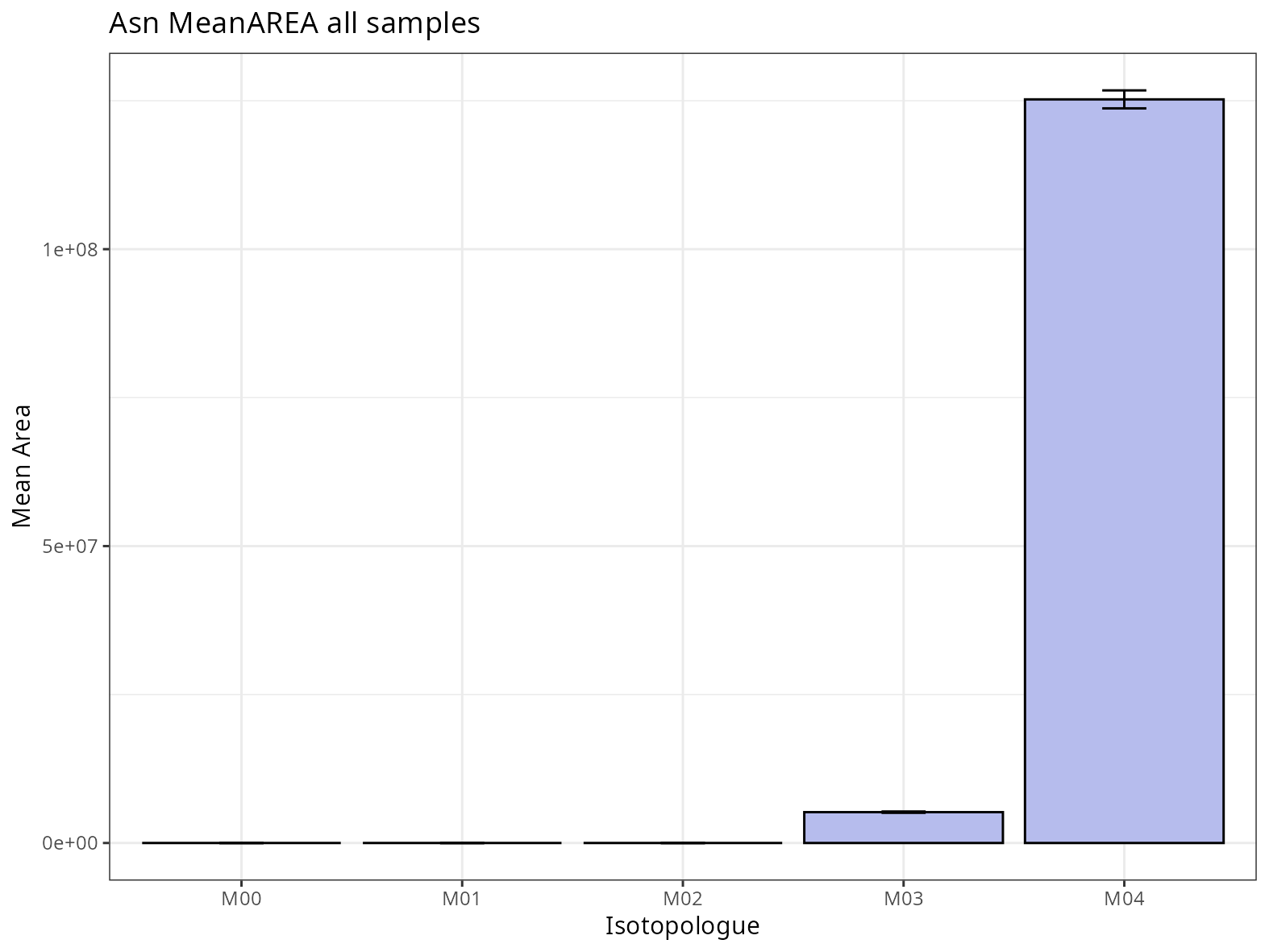

### AREA_AA_Asp.png

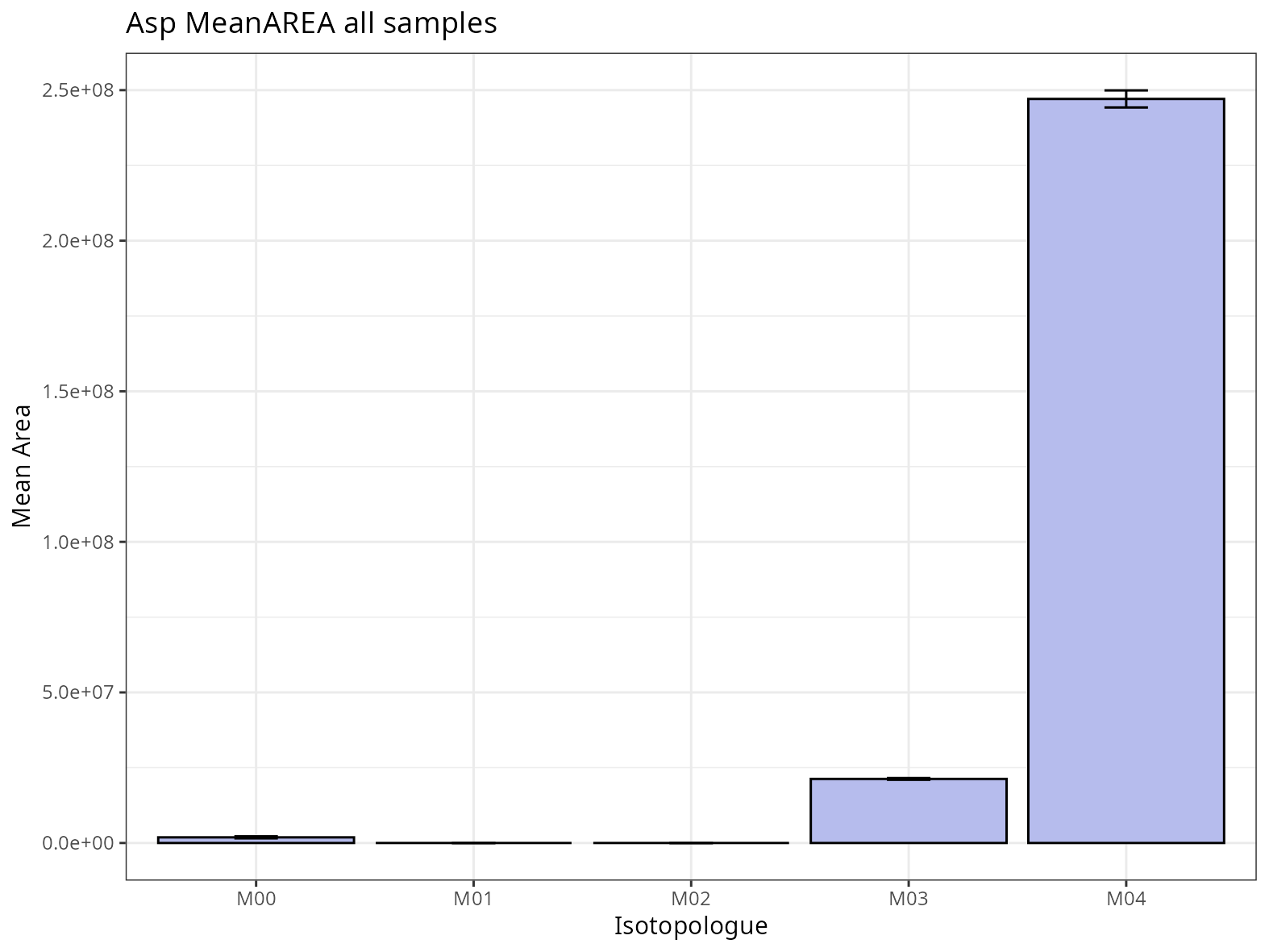

### AREA_AA_Gln.png

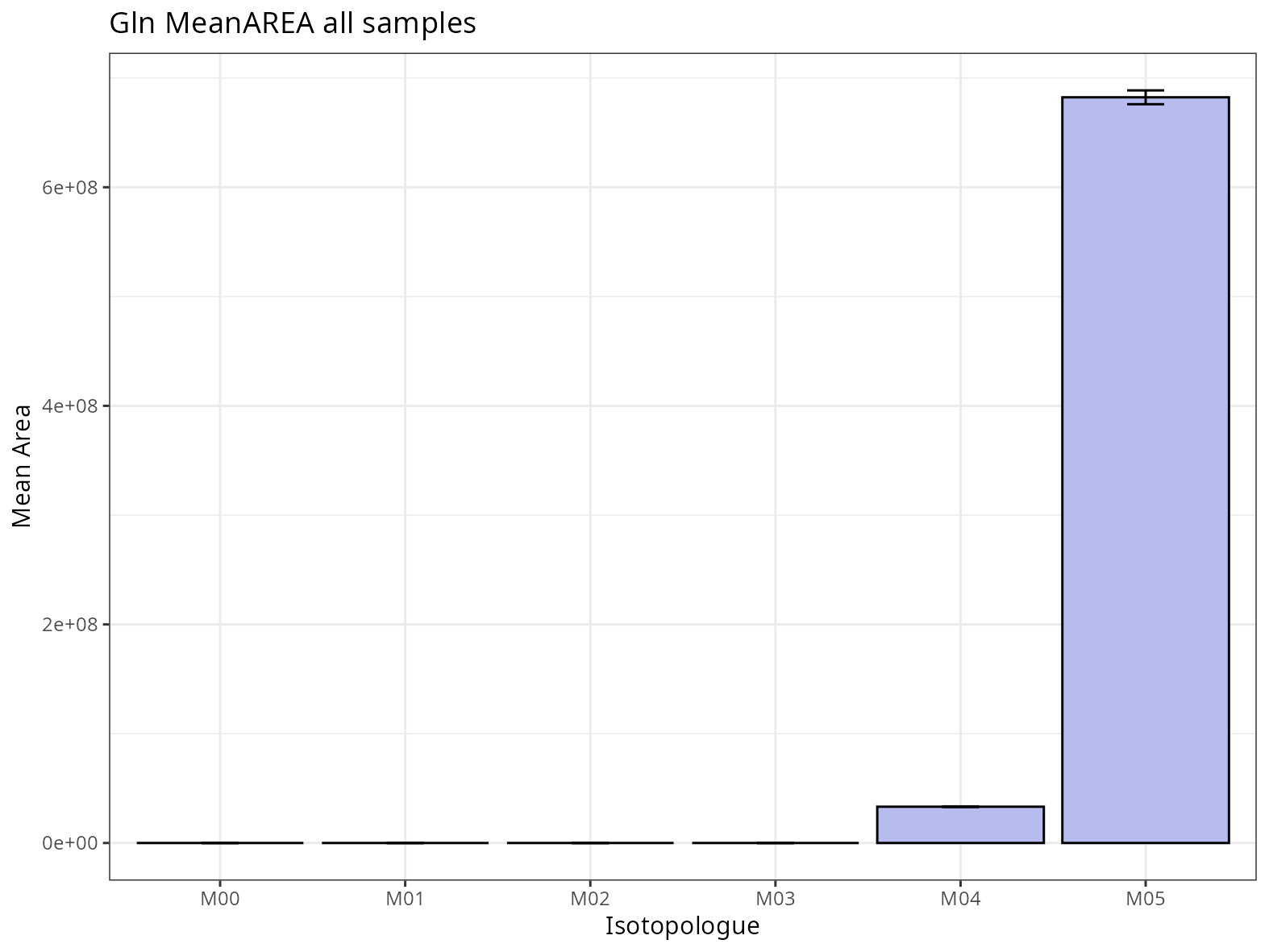

### AREA_AA_Glu.png

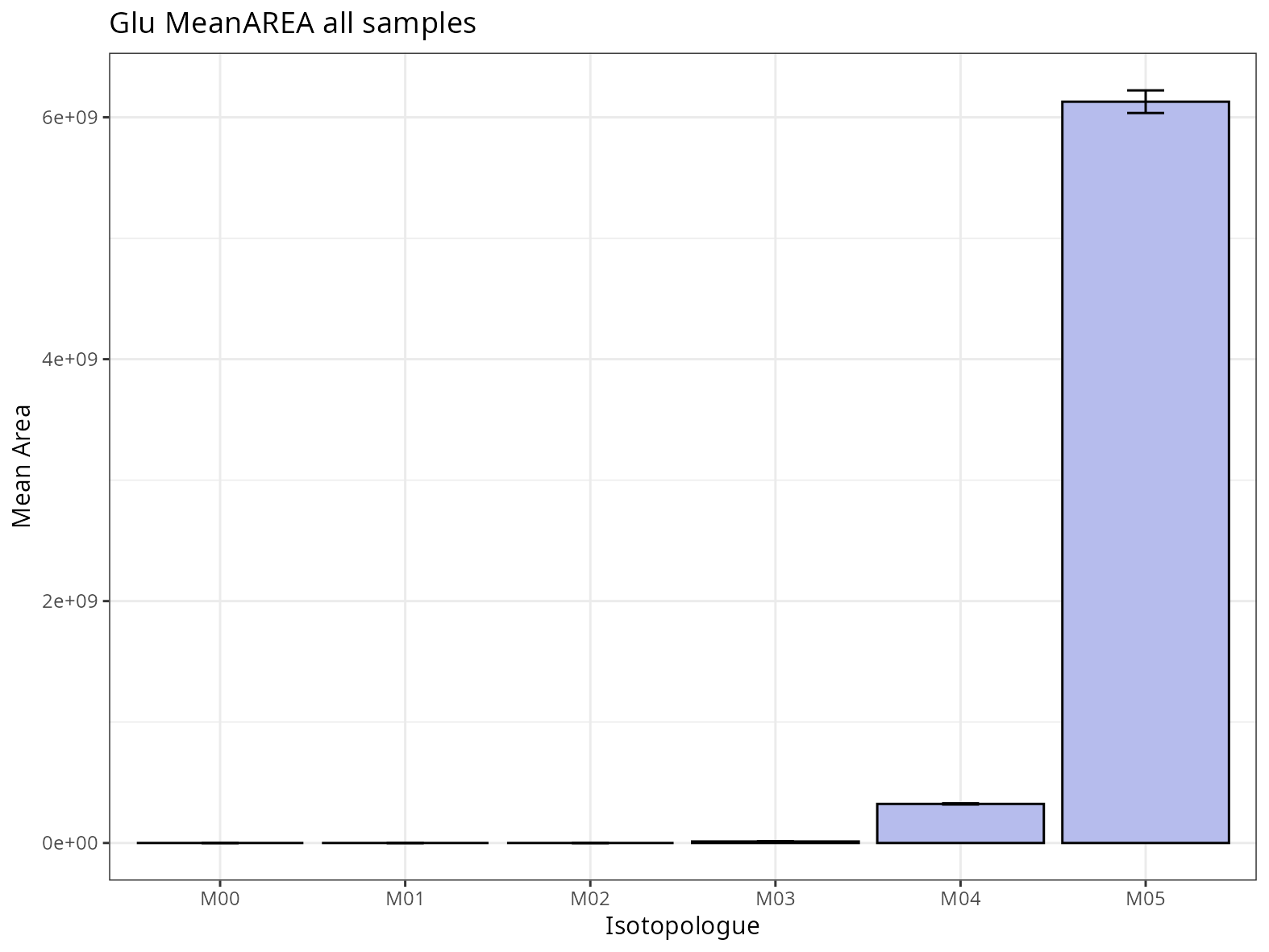

### AREA_AA_Gly.png

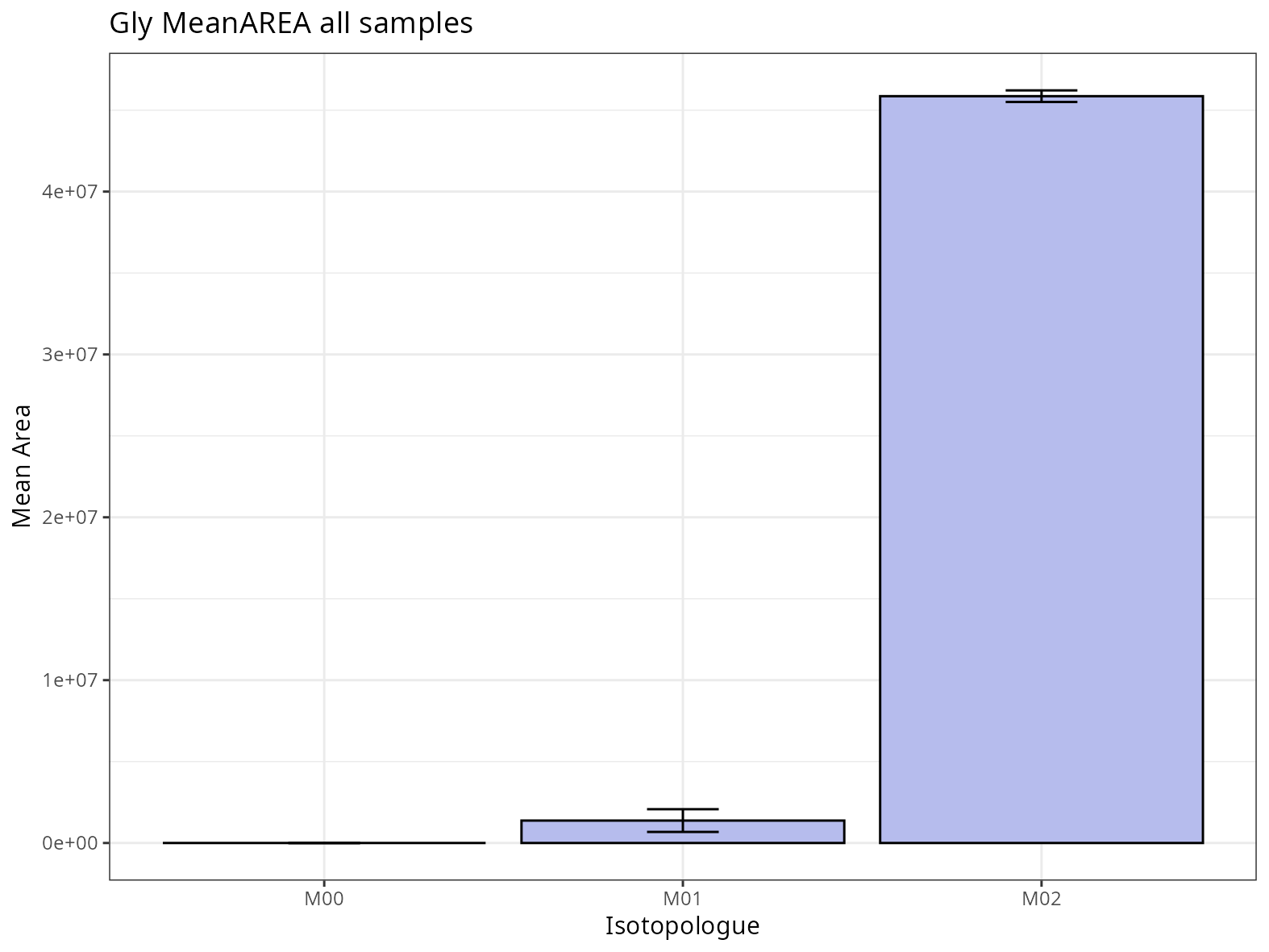

### AREA_AA_His.png

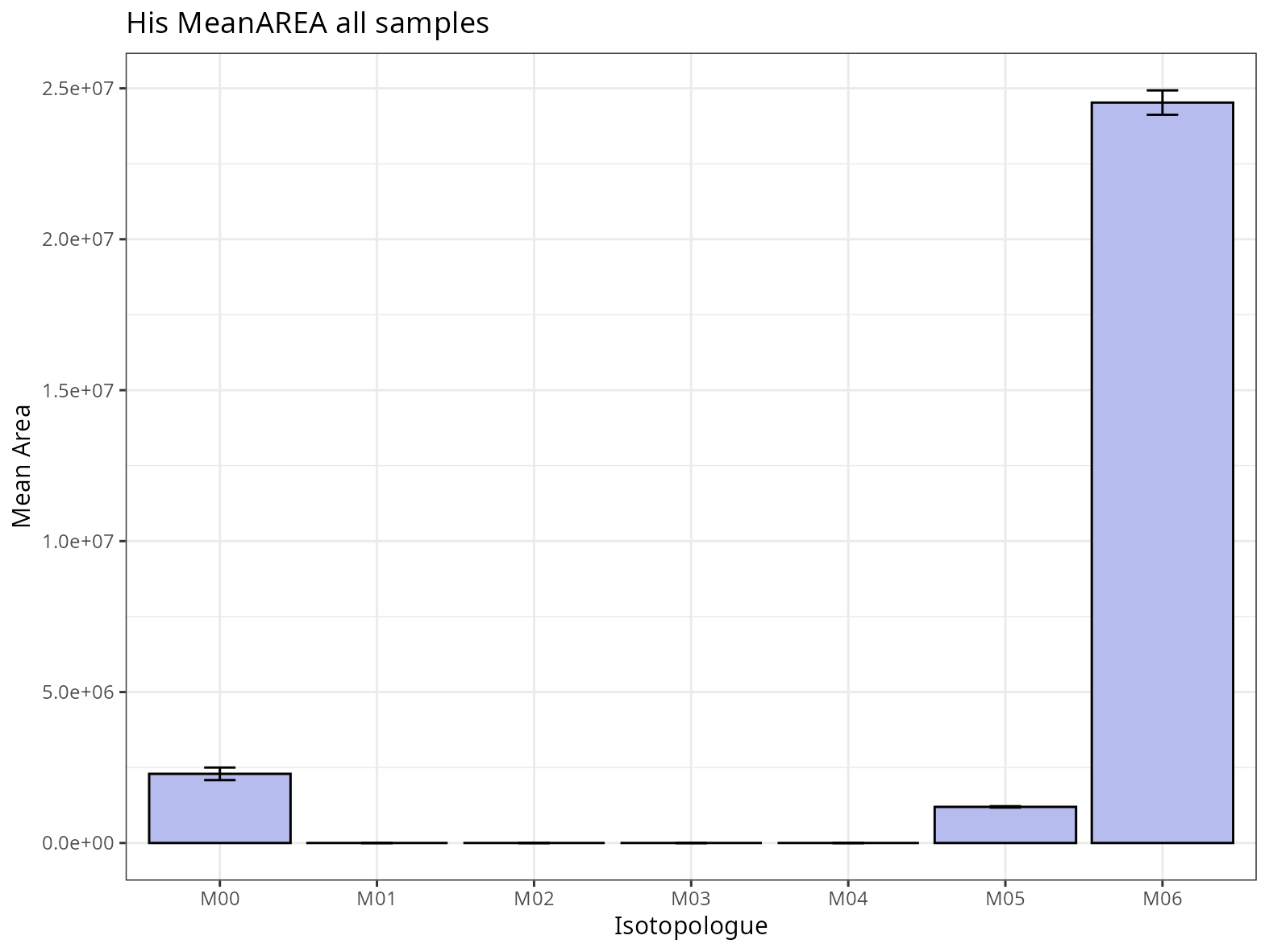

### AREA_AA_Ile.png

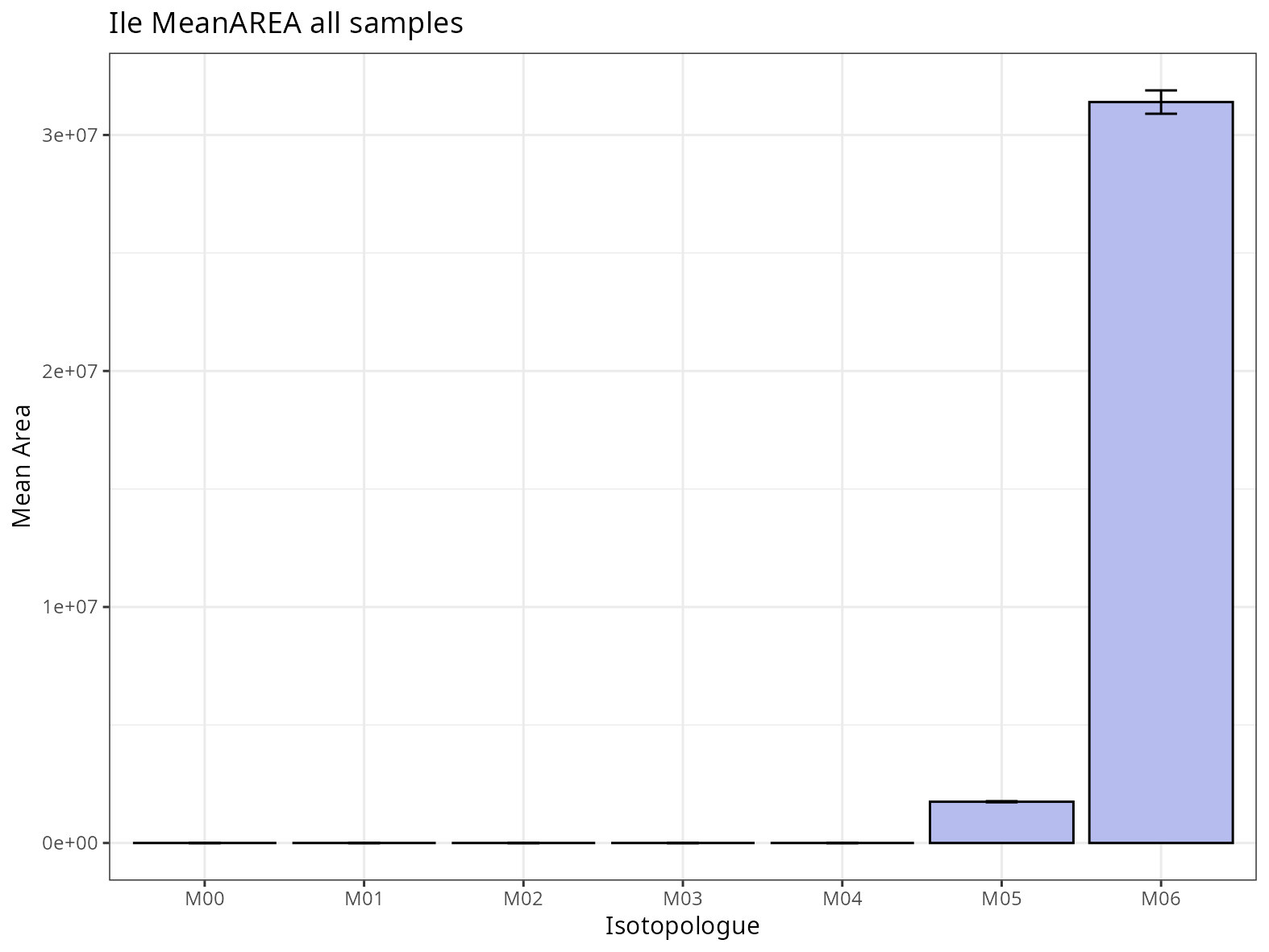

### AREA_AA_Leu.png

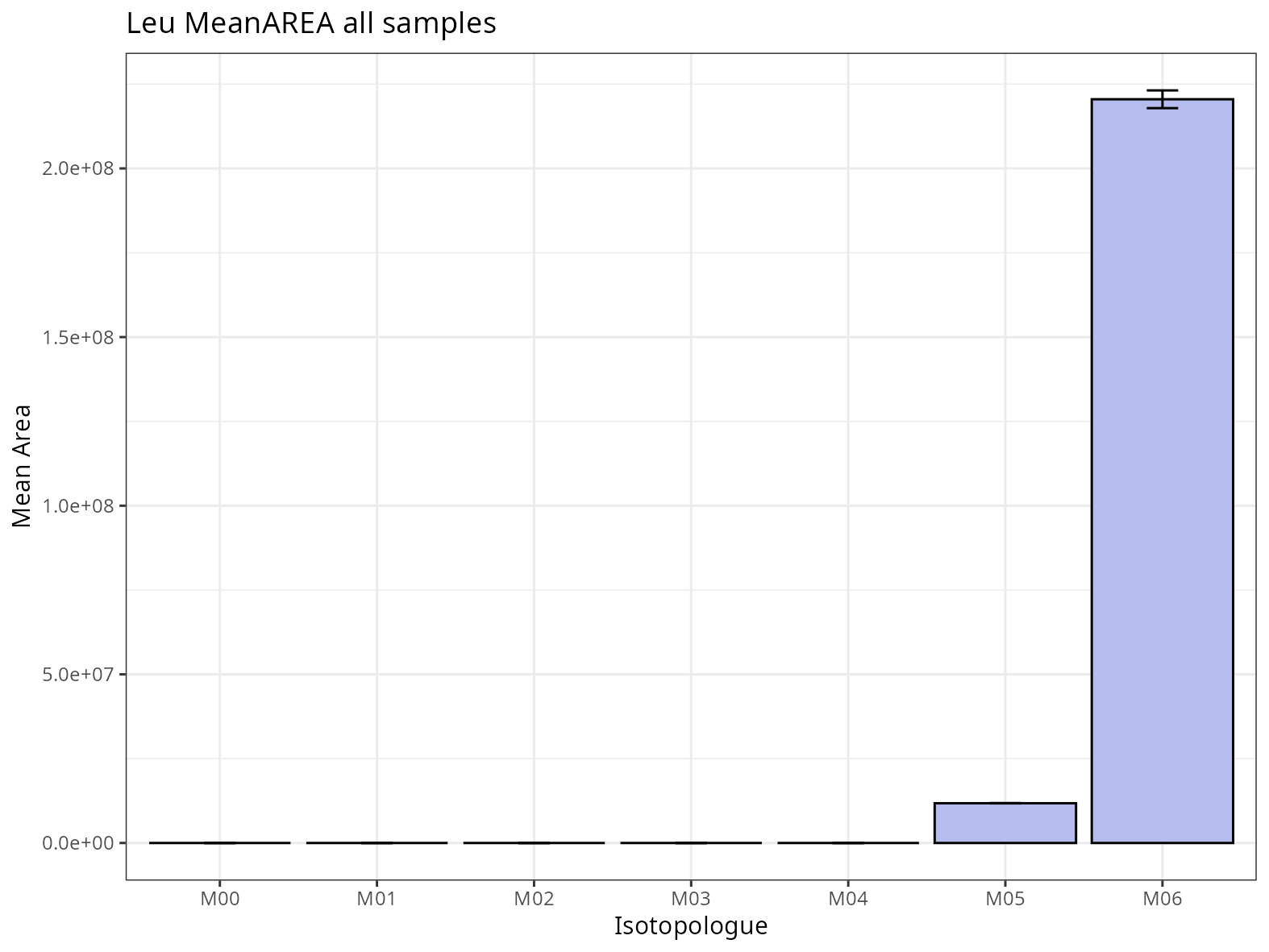

### AREA_AA_Lys.png

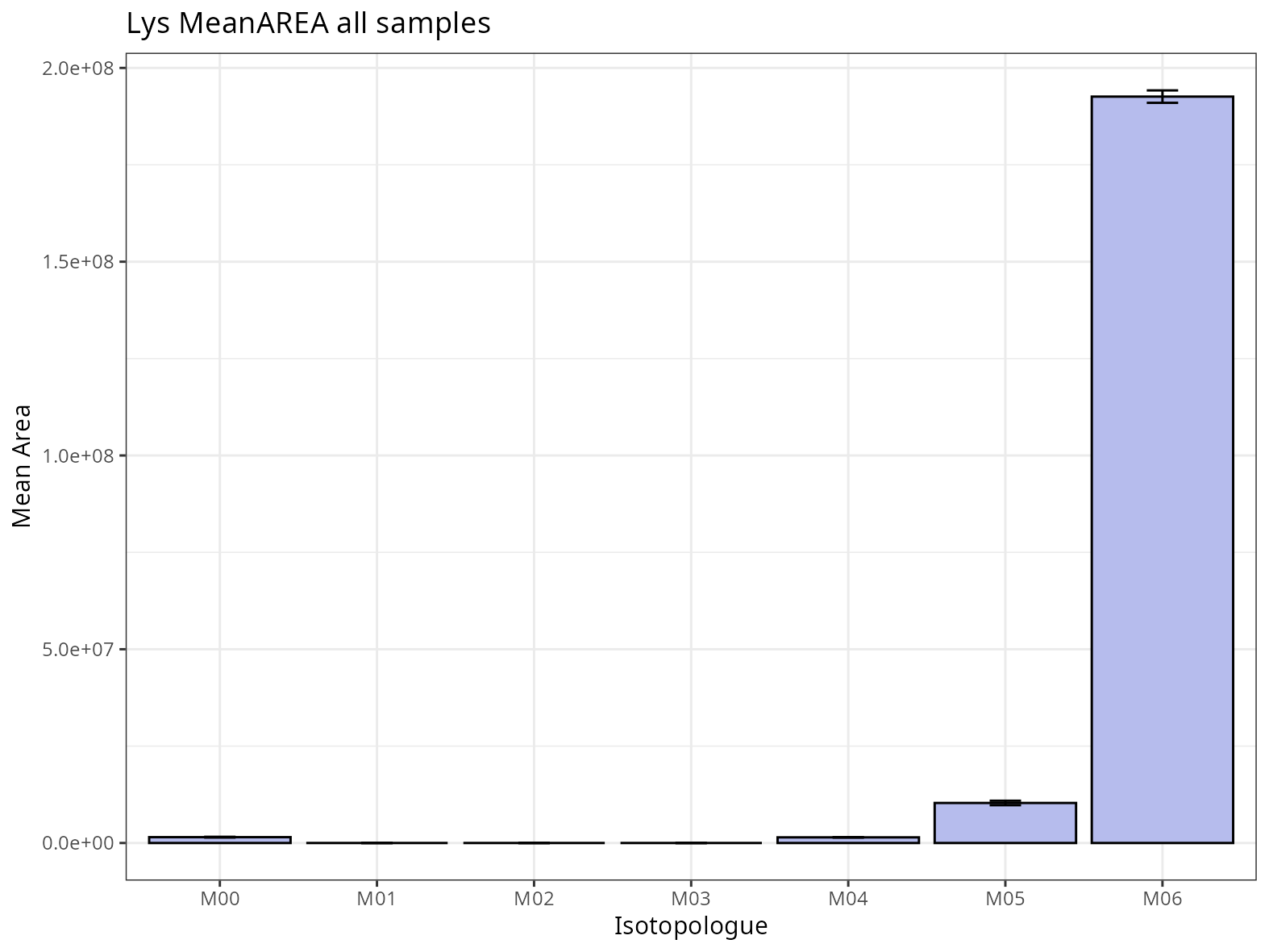

### AREA_AA_Met.png

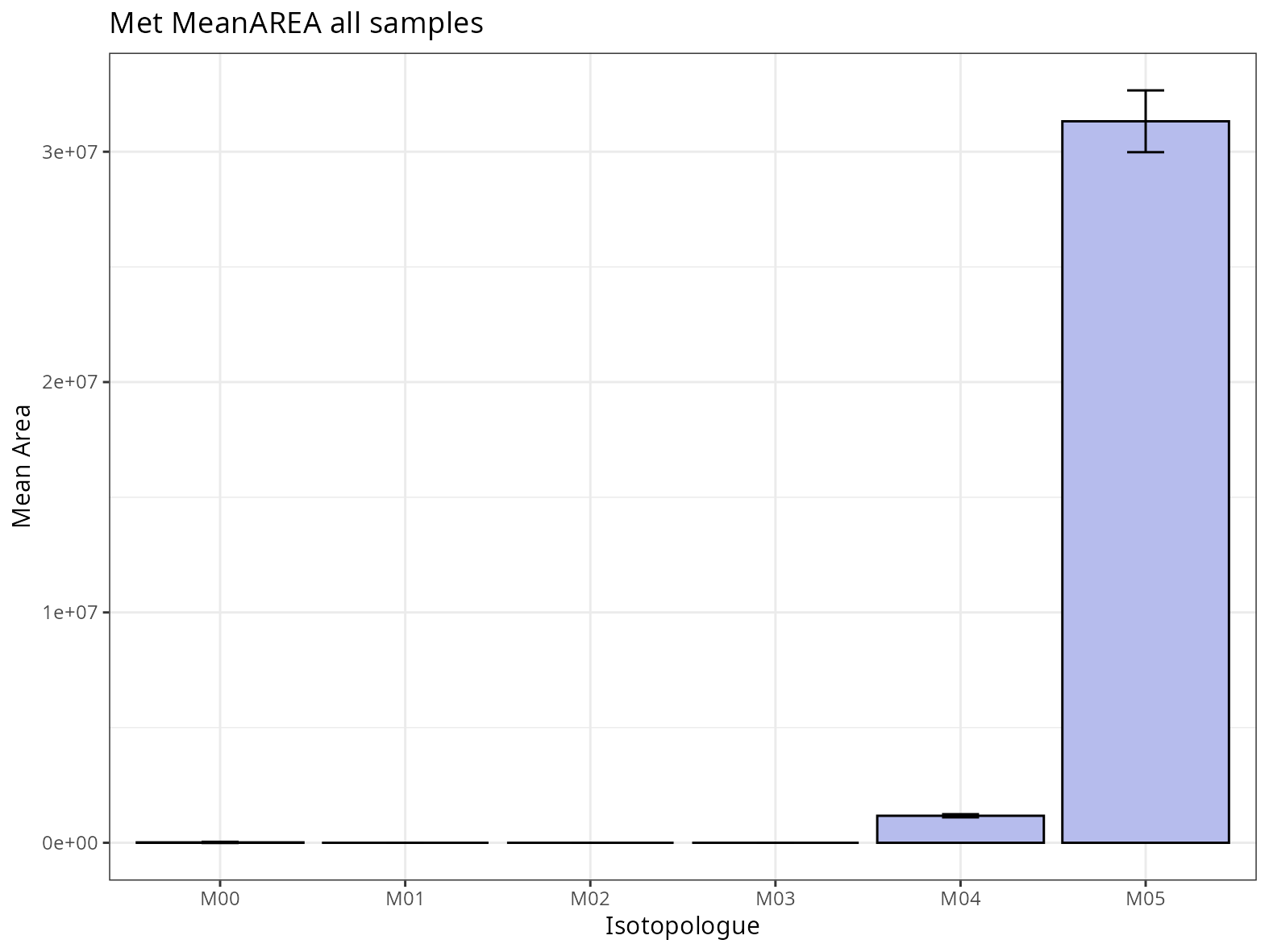

### AREA_AA_Norv.png

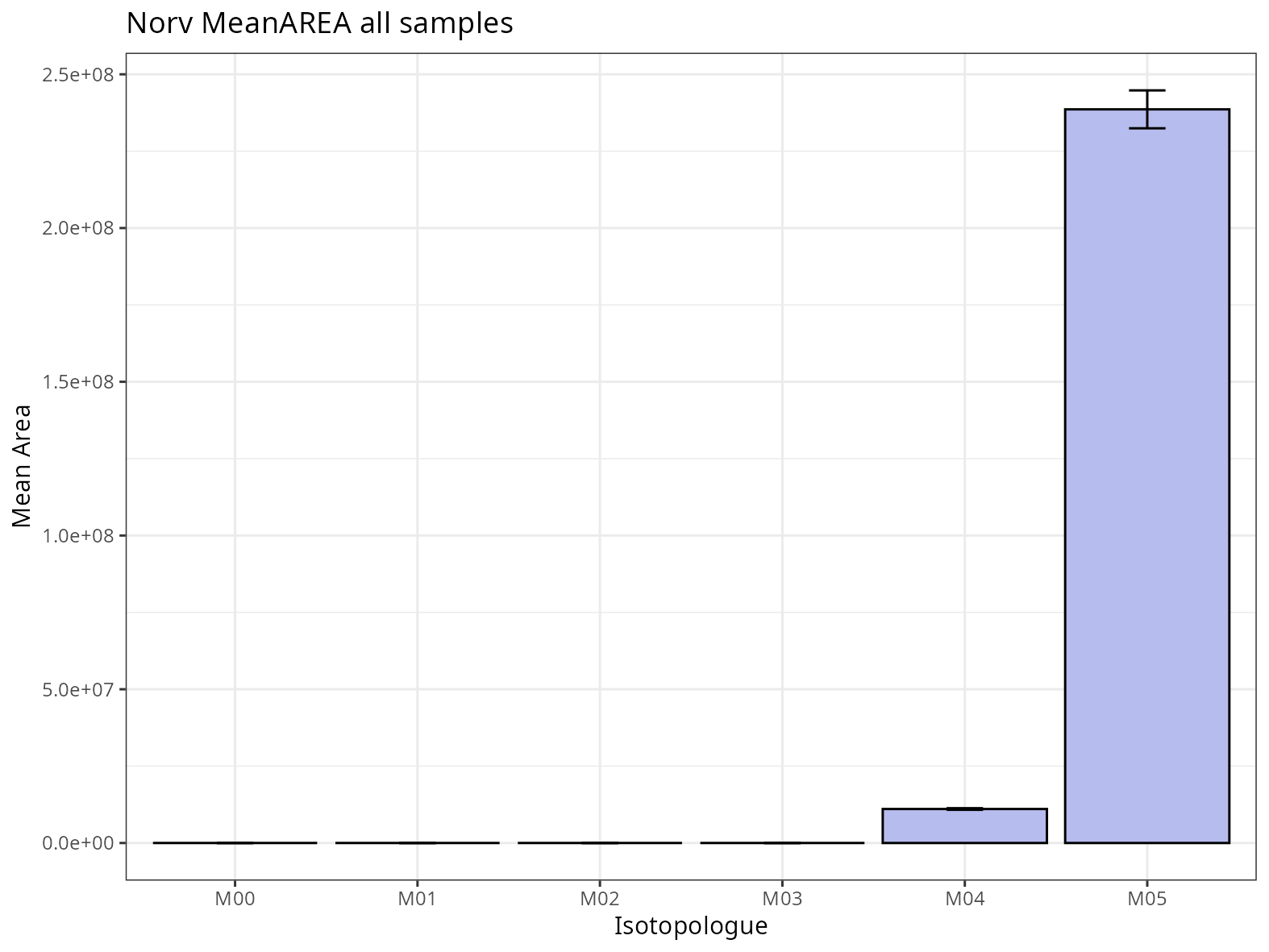

### AREA_AA_OHProline.png

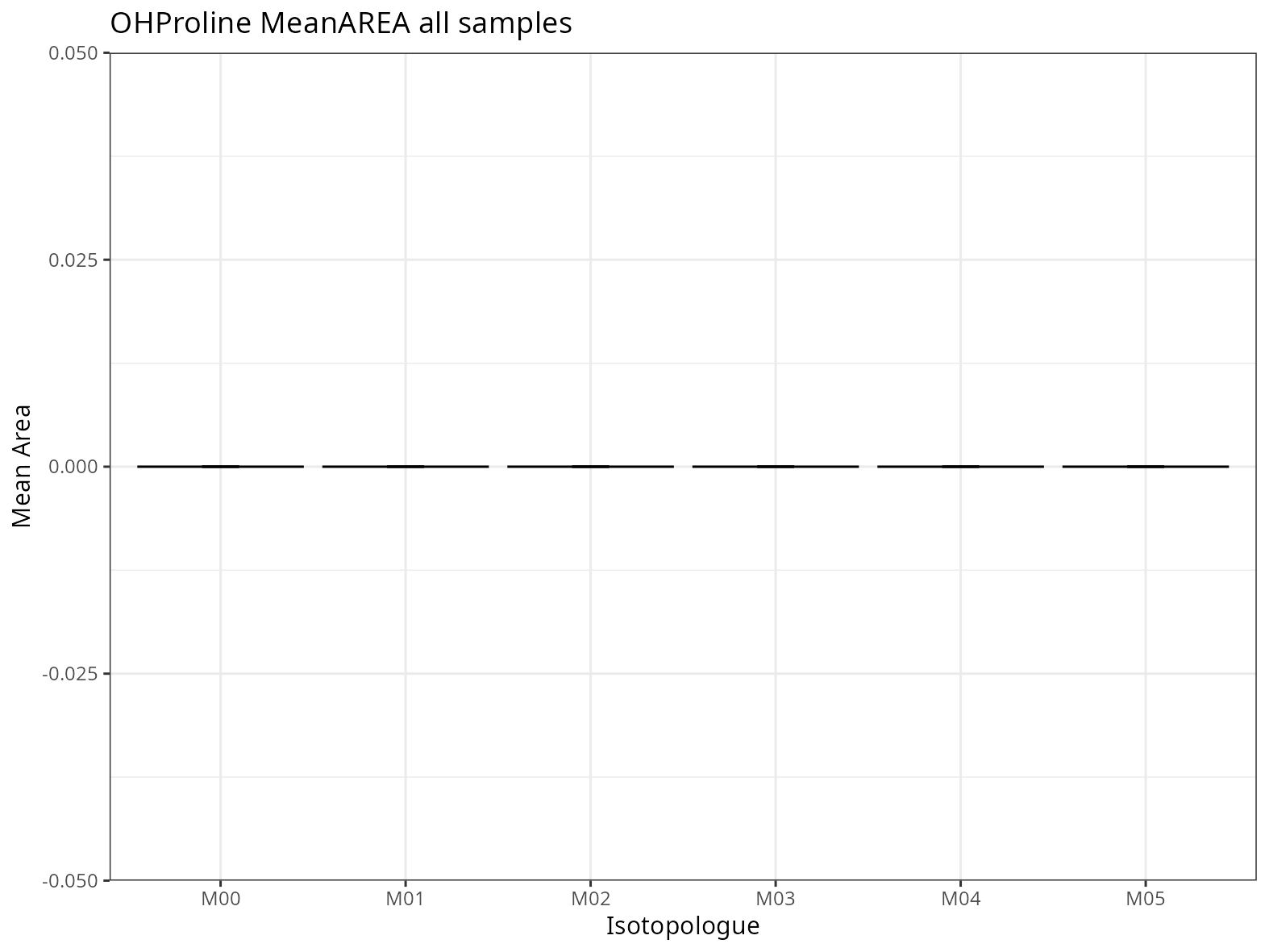

### AREA_AA_Phe.png

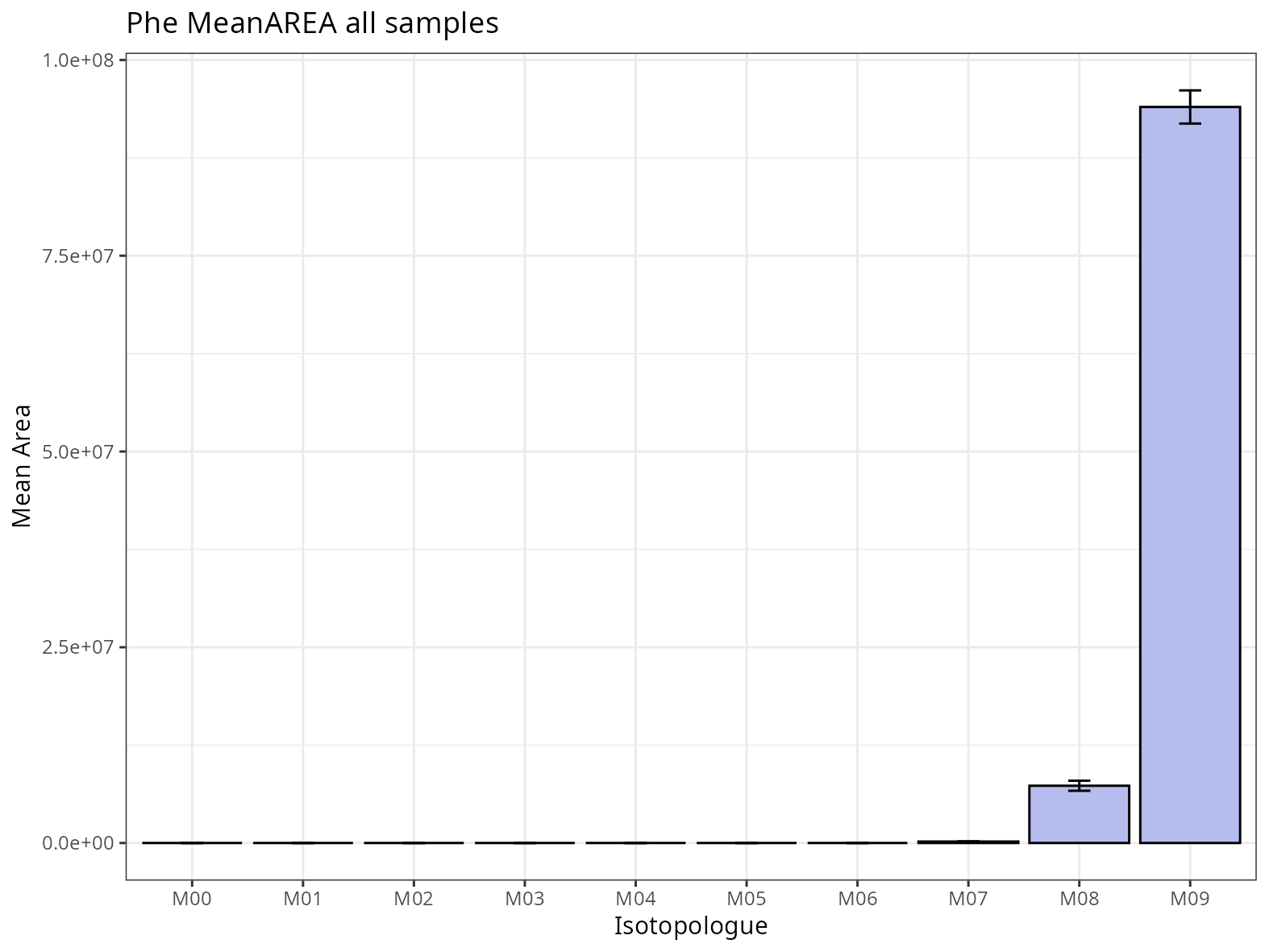

### AREA_AA_Pro.png

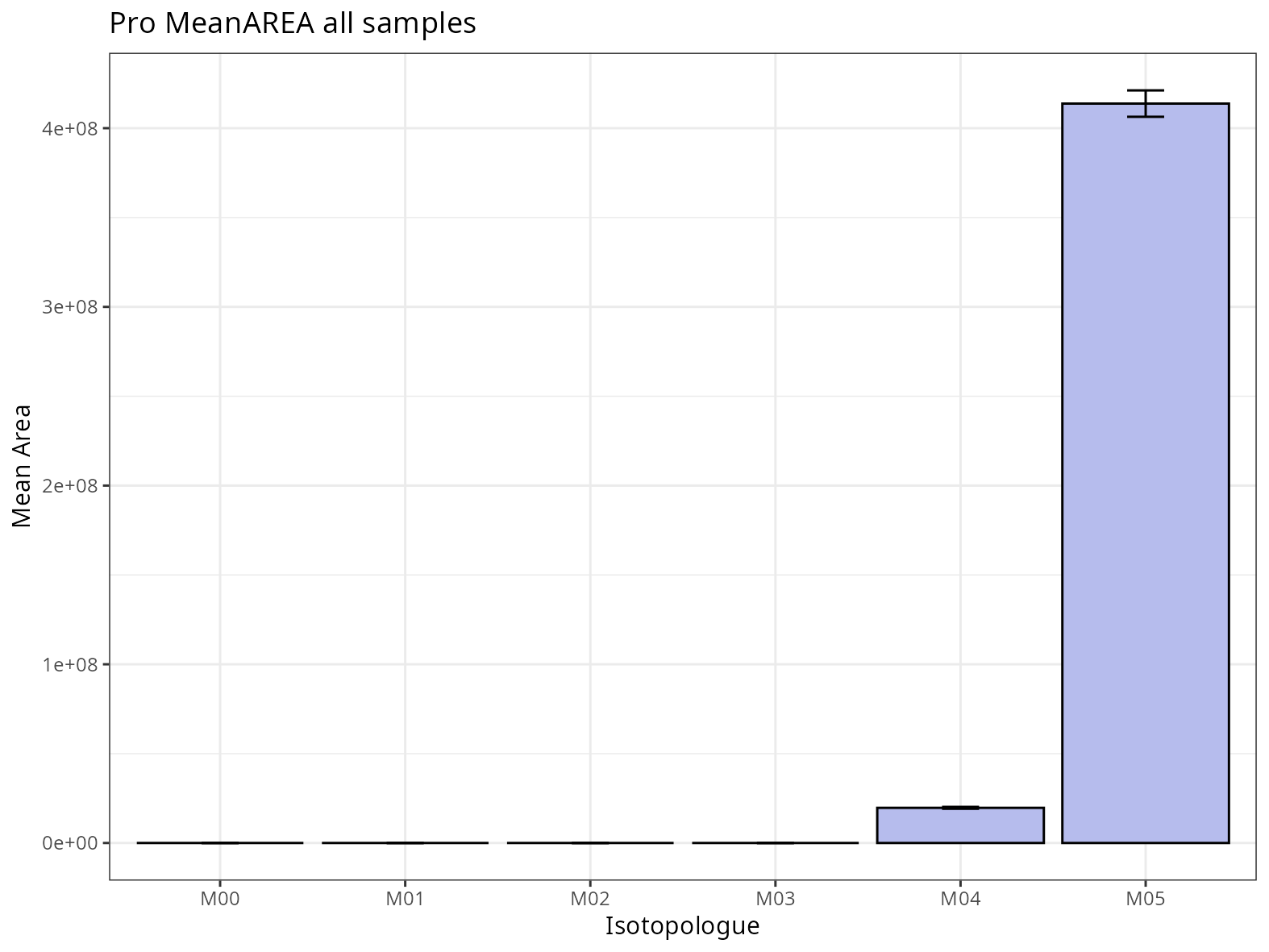

### AREA_AA_Ser.png

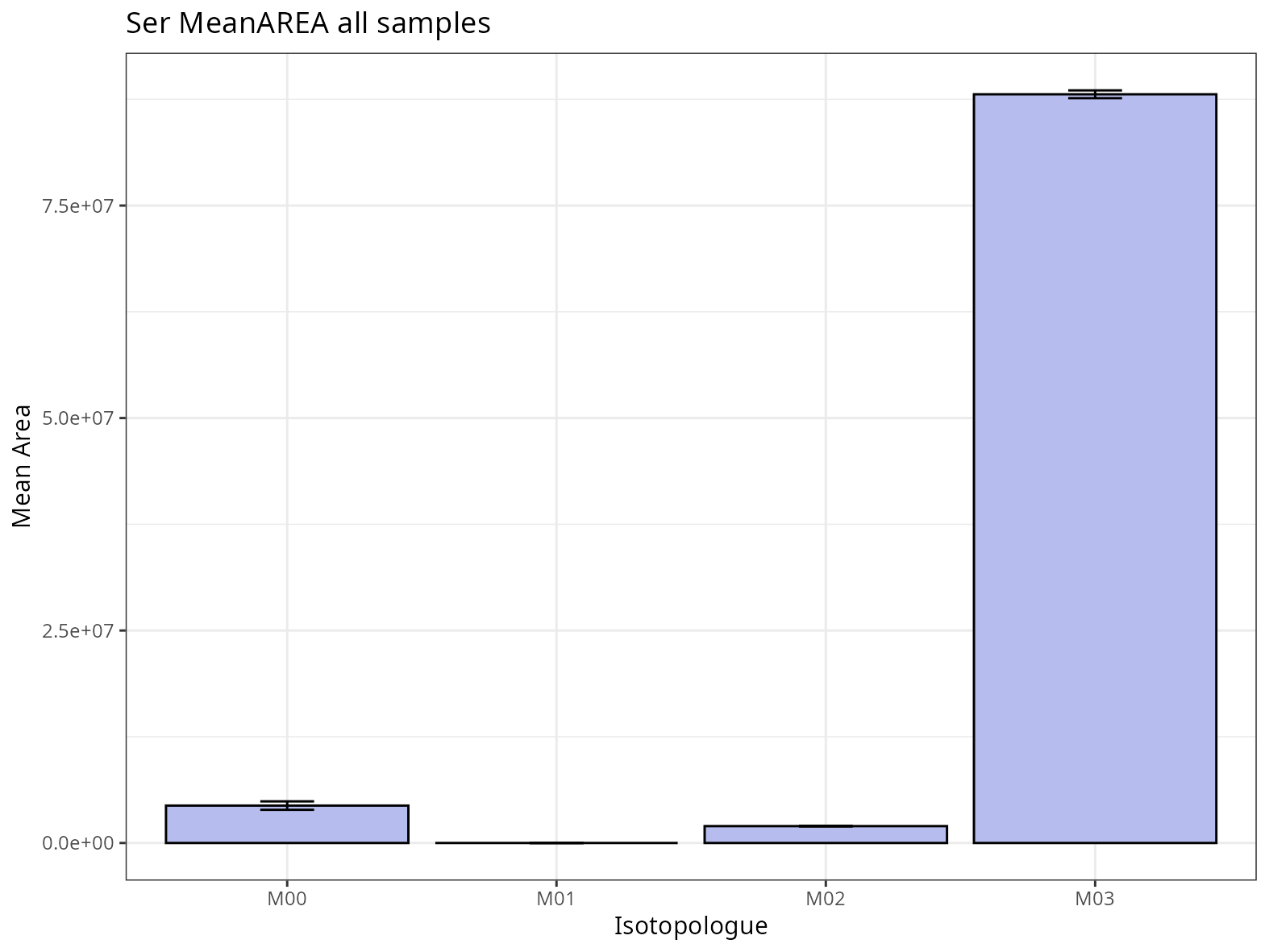

### AREA_AA_Thr.png

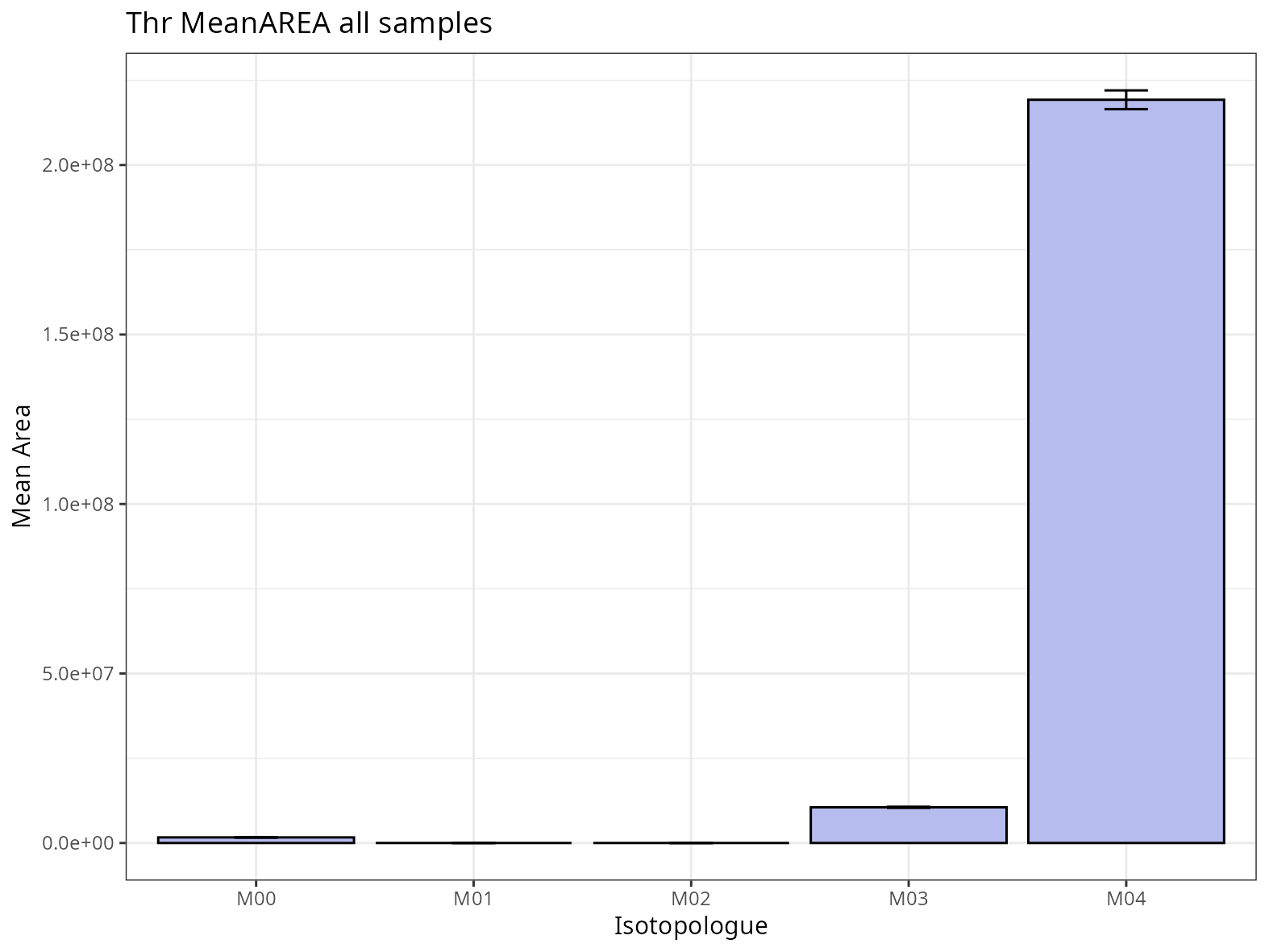

### AREA_AA_Trp.png

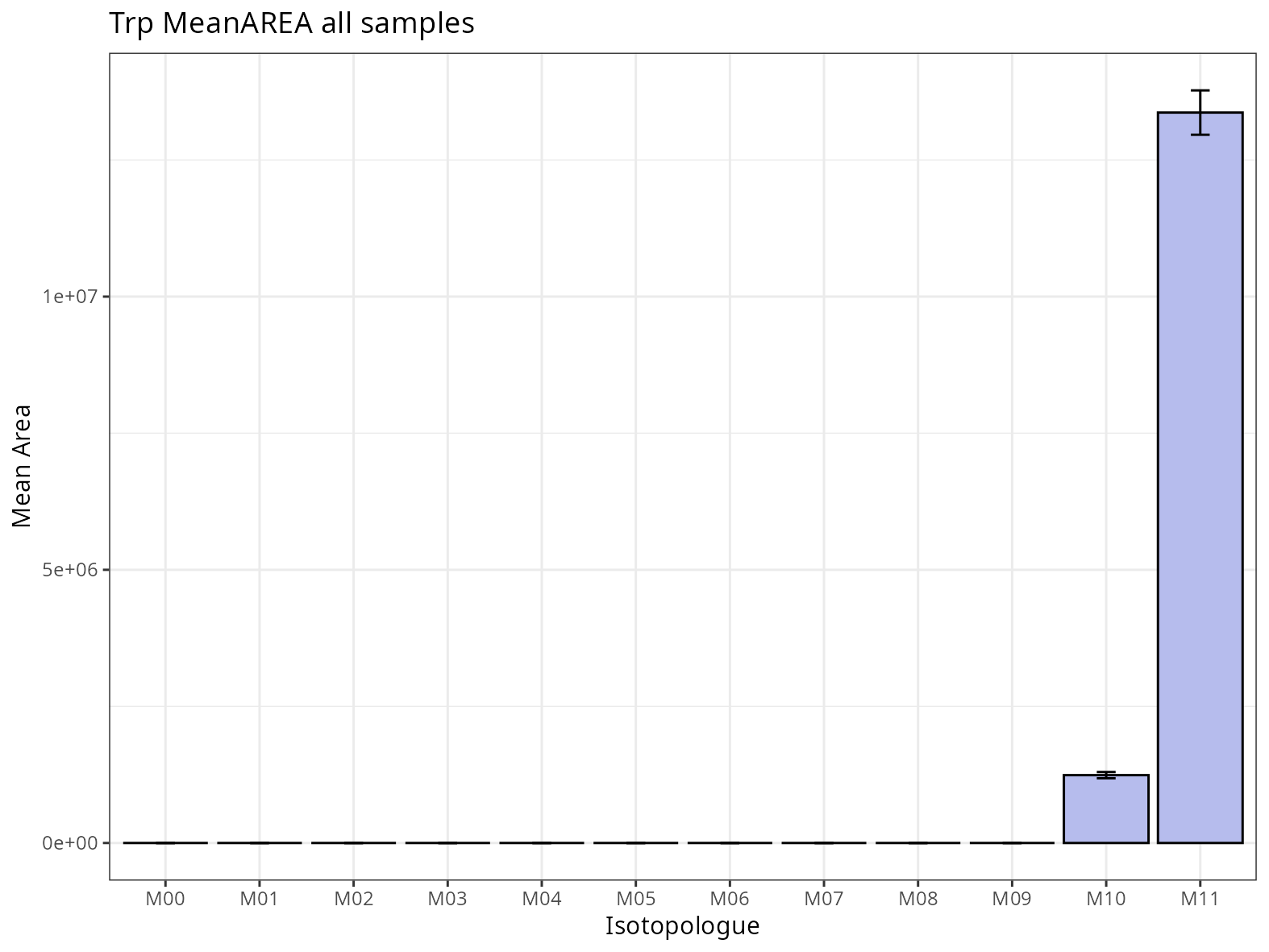

### AREA_AA_Tyr.png

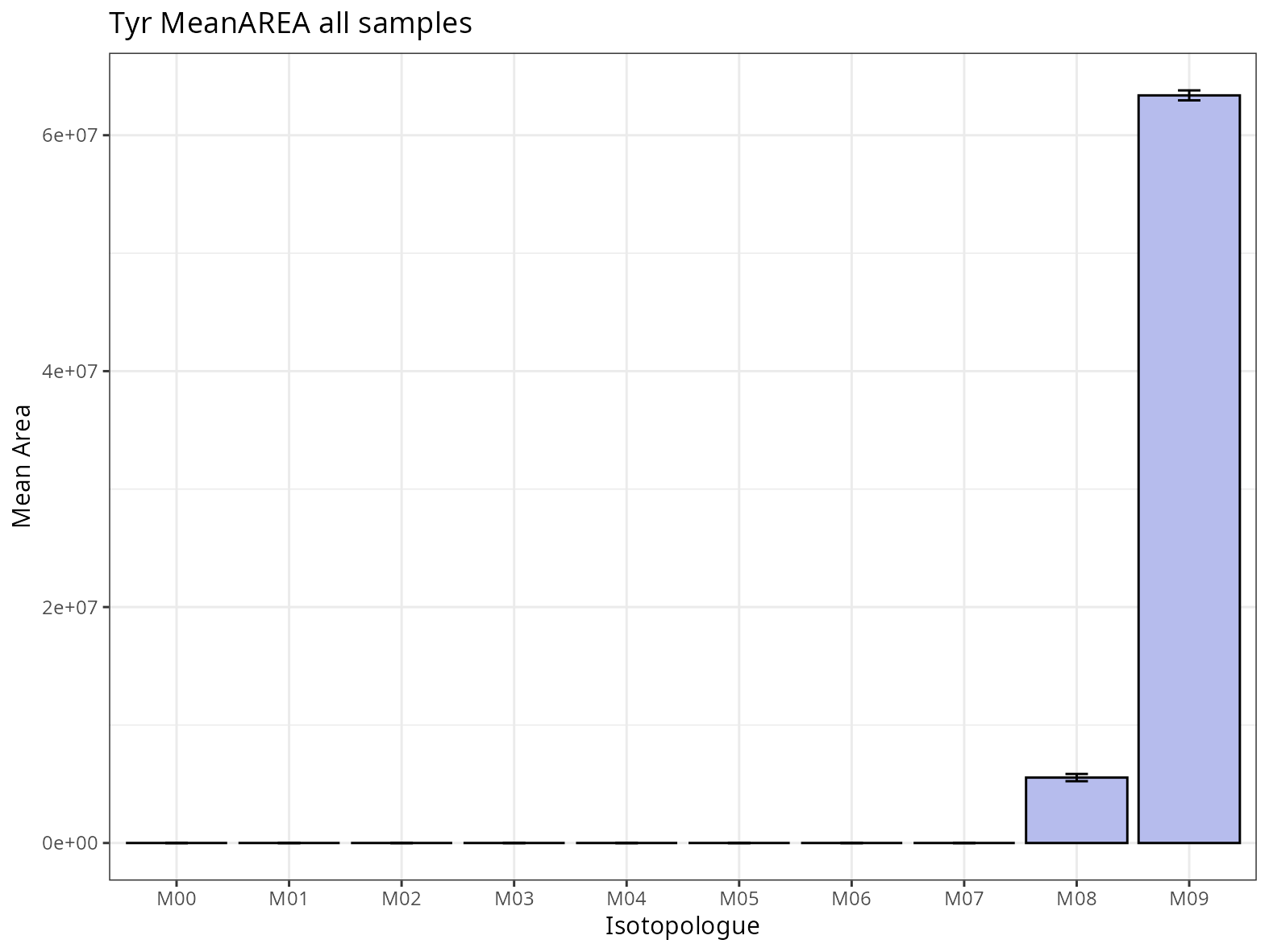

### AREA_AA_Val.png

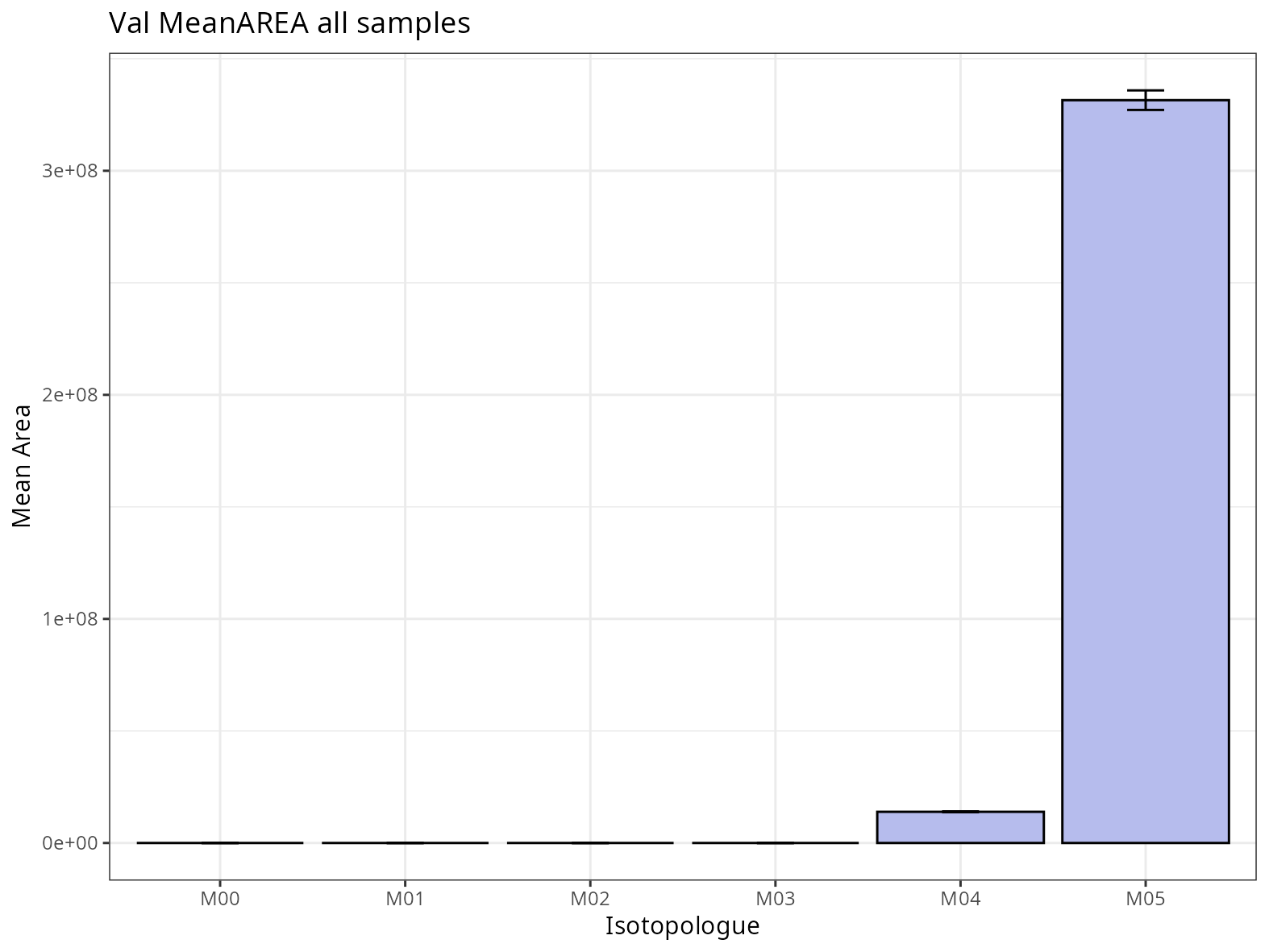

### AREA_Met Cycle_CSH.png

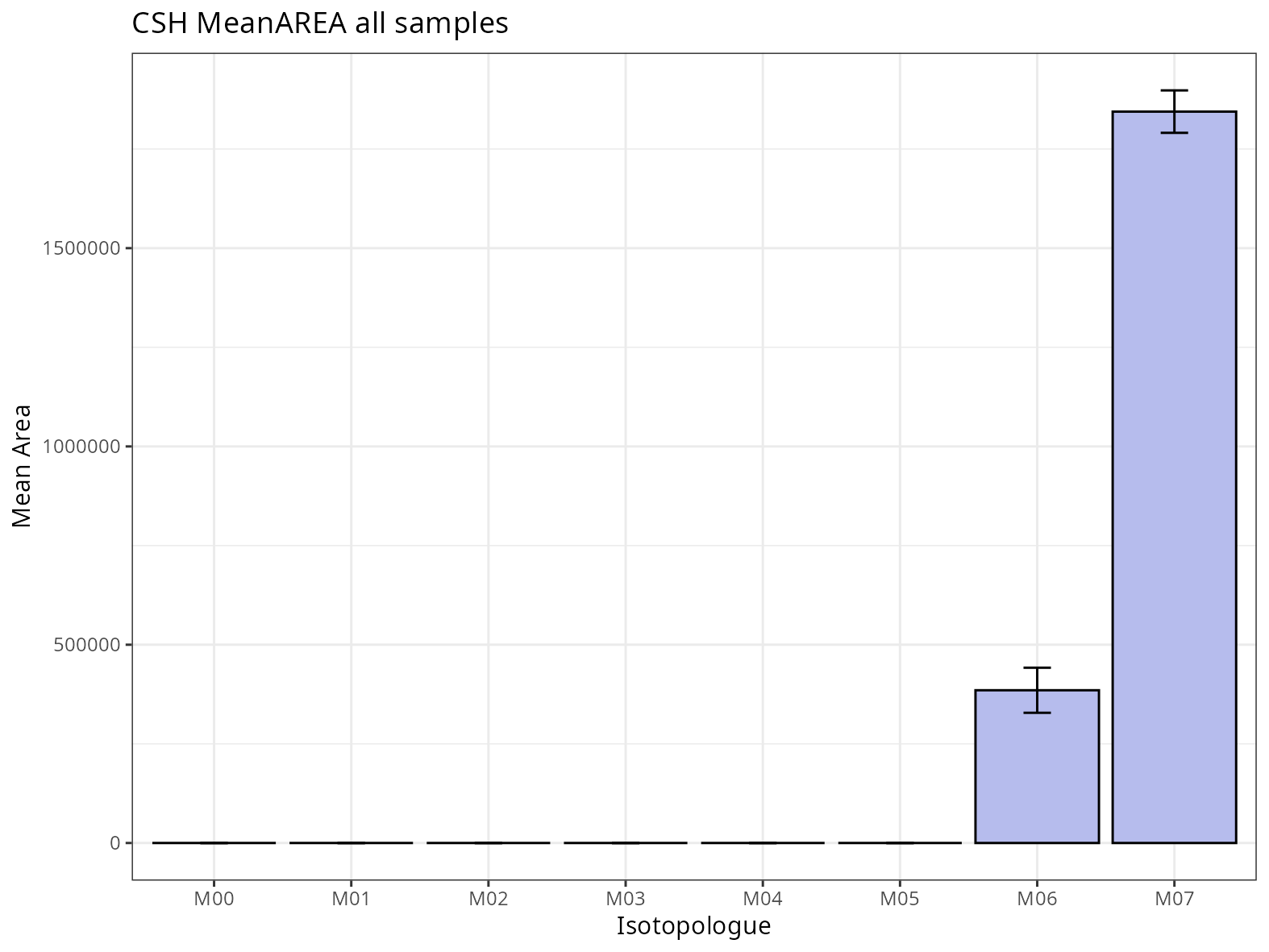

### AREA_Met Cycle_GABA.png

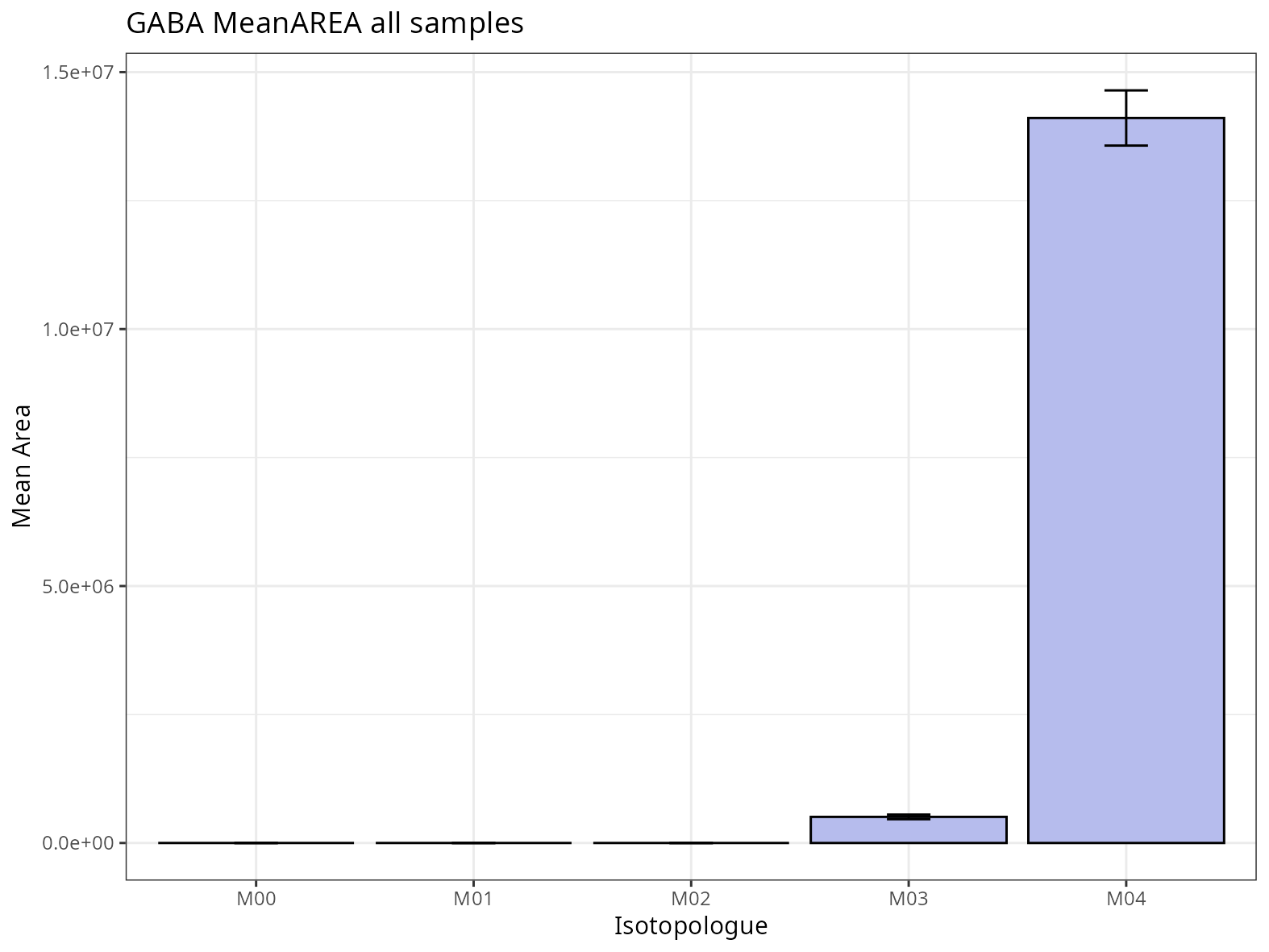

### AREA_Met Cycle_GSH.png

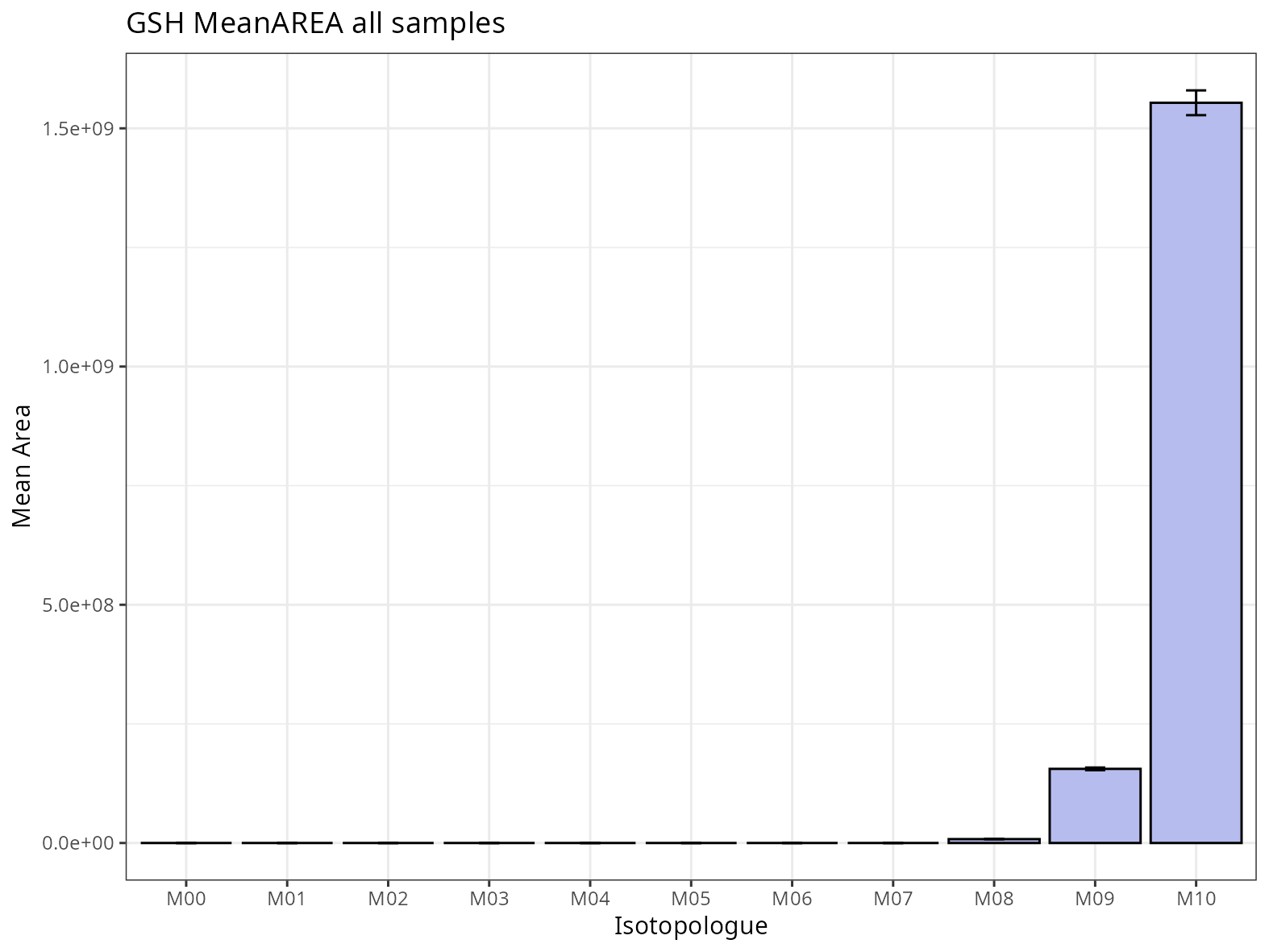

### AREA_Met Cycle_HomoCys.png

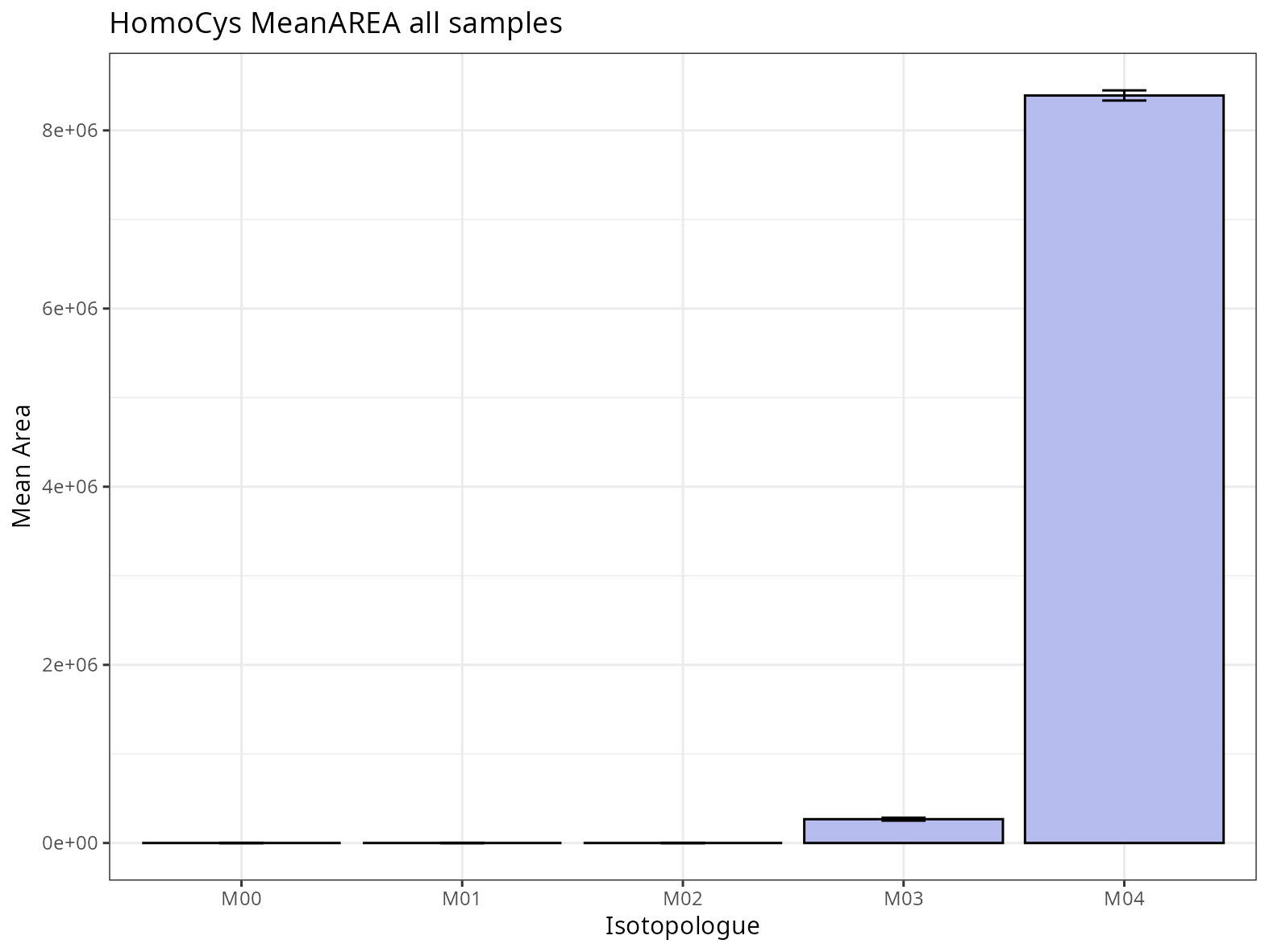

### AREA_Met Cycle_SAH.png

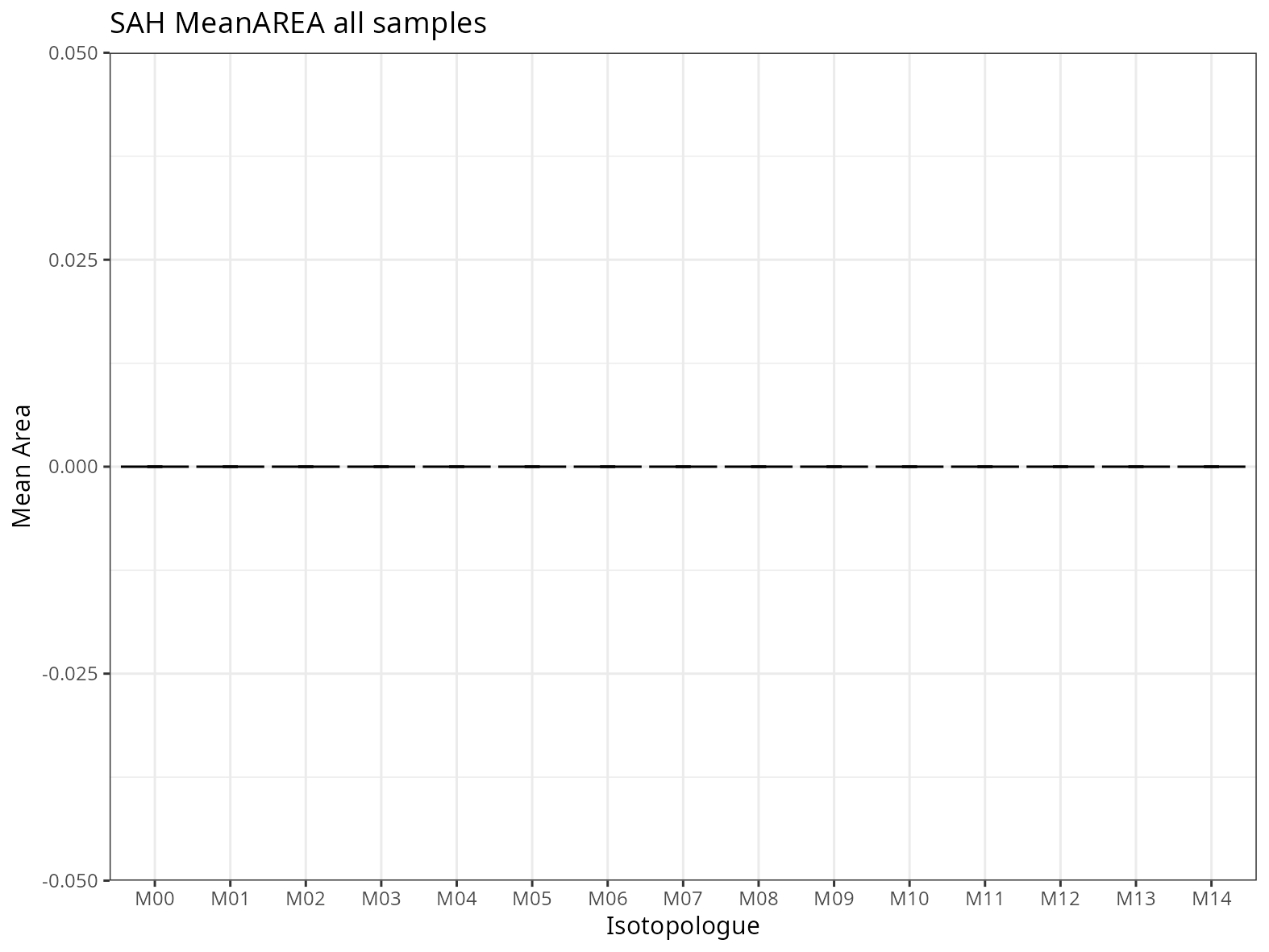

### AREA_Met Cycle_SAM.png

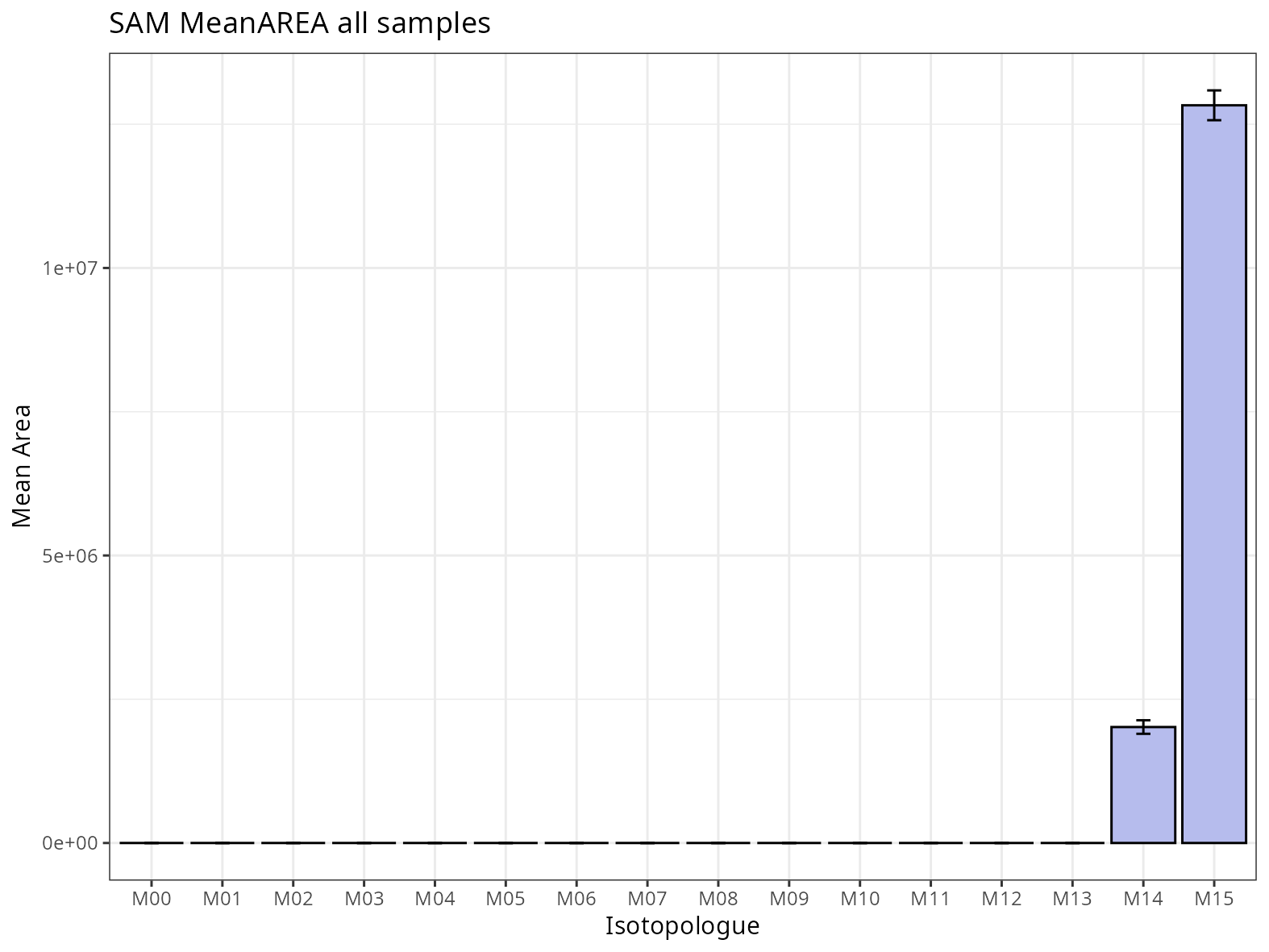

### AREA_NoClass_3HMGCoA.png

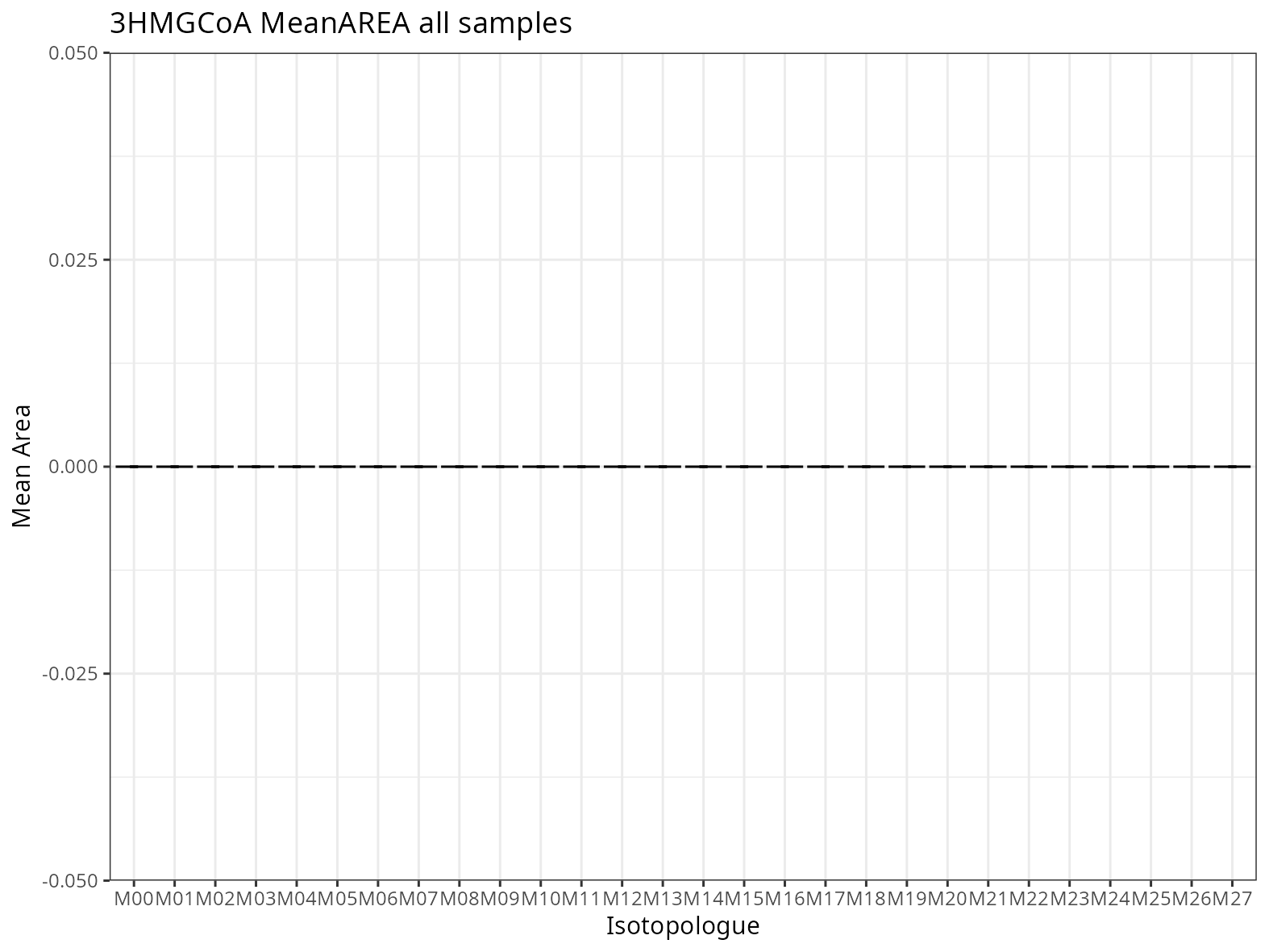

### AREA_NoClass_AcetylCoA.png

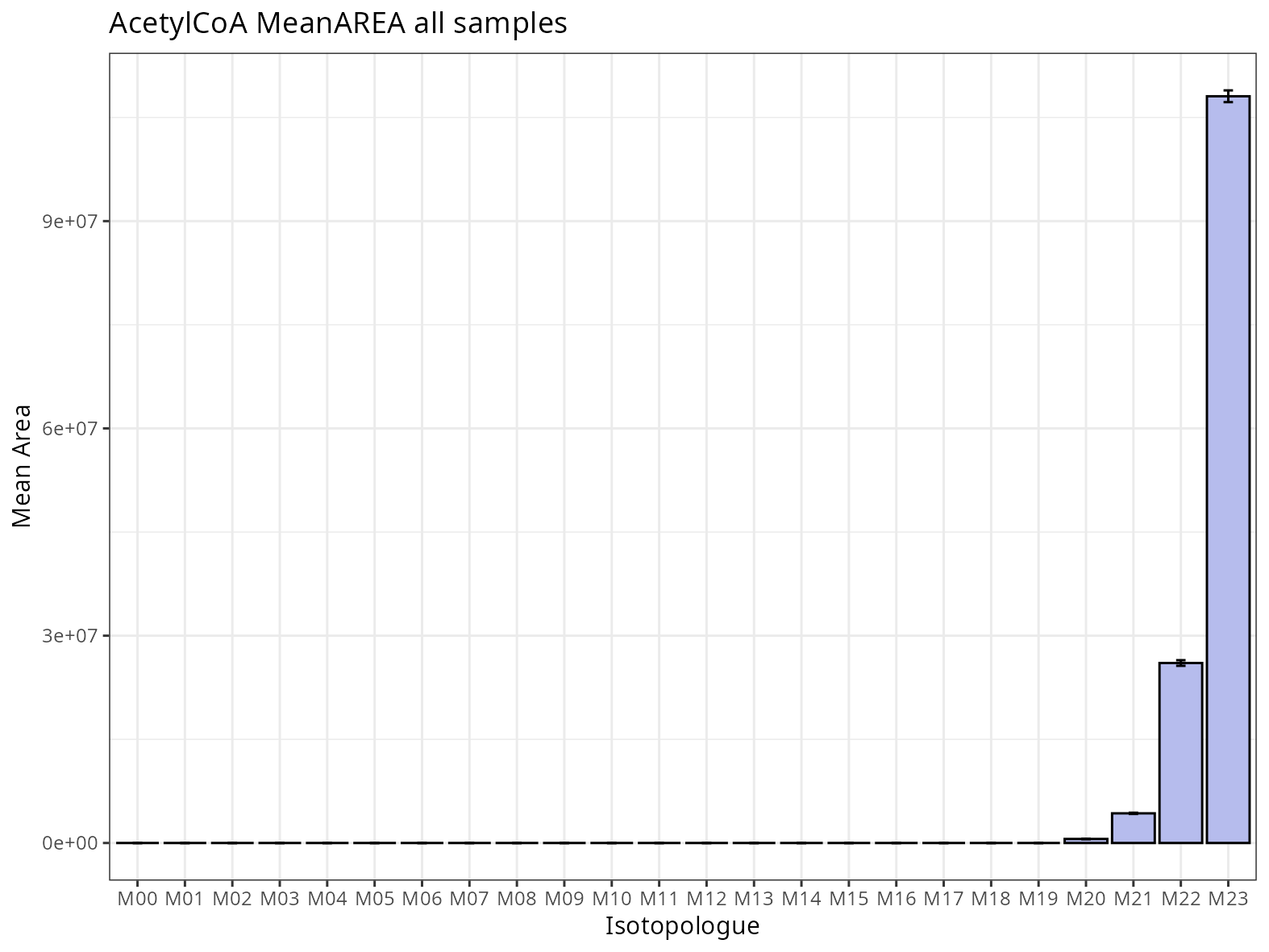

### AREA_NoClass_ButyrylCoA.png

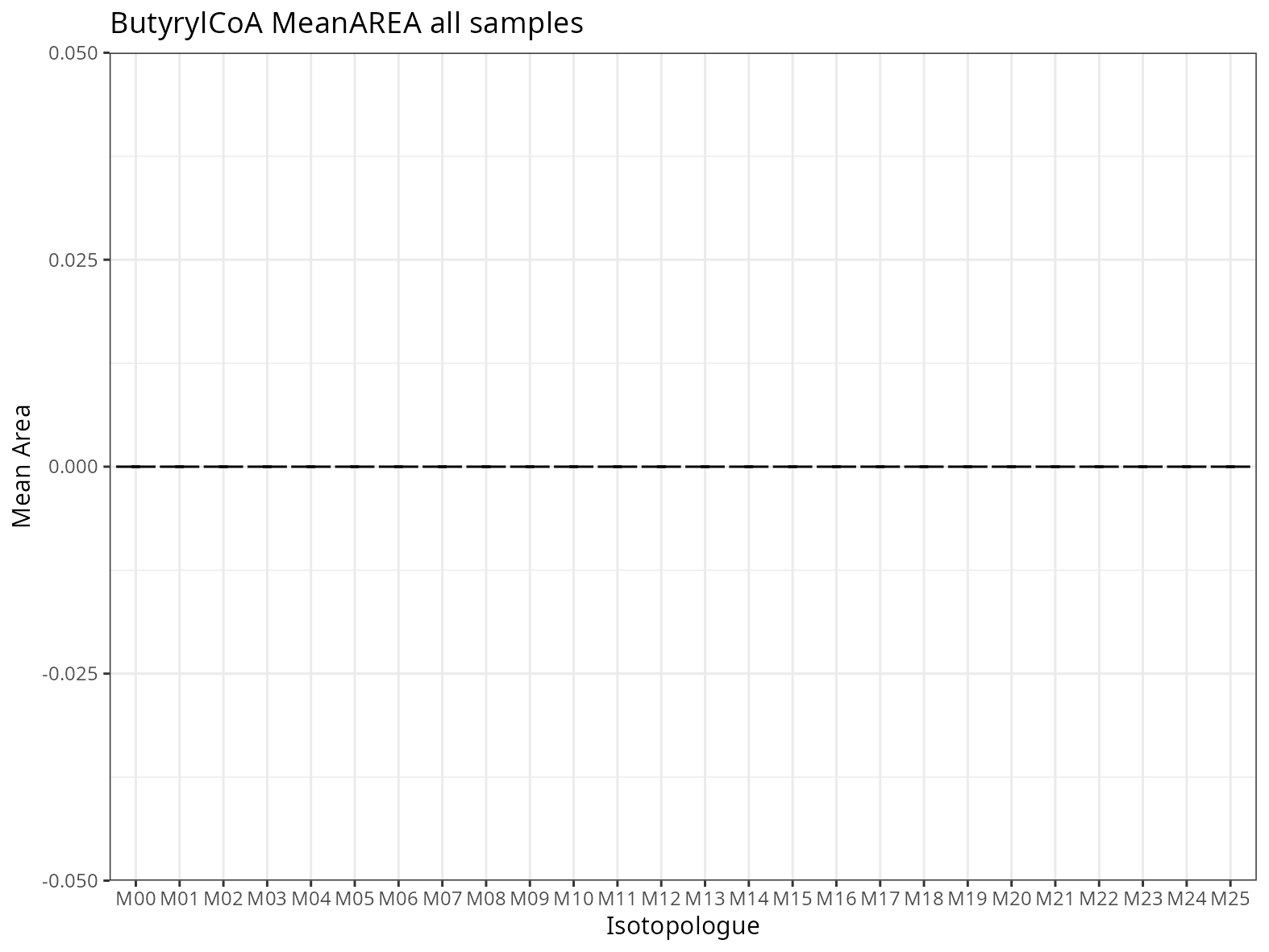

### AREA_NoClass_CoASH.png

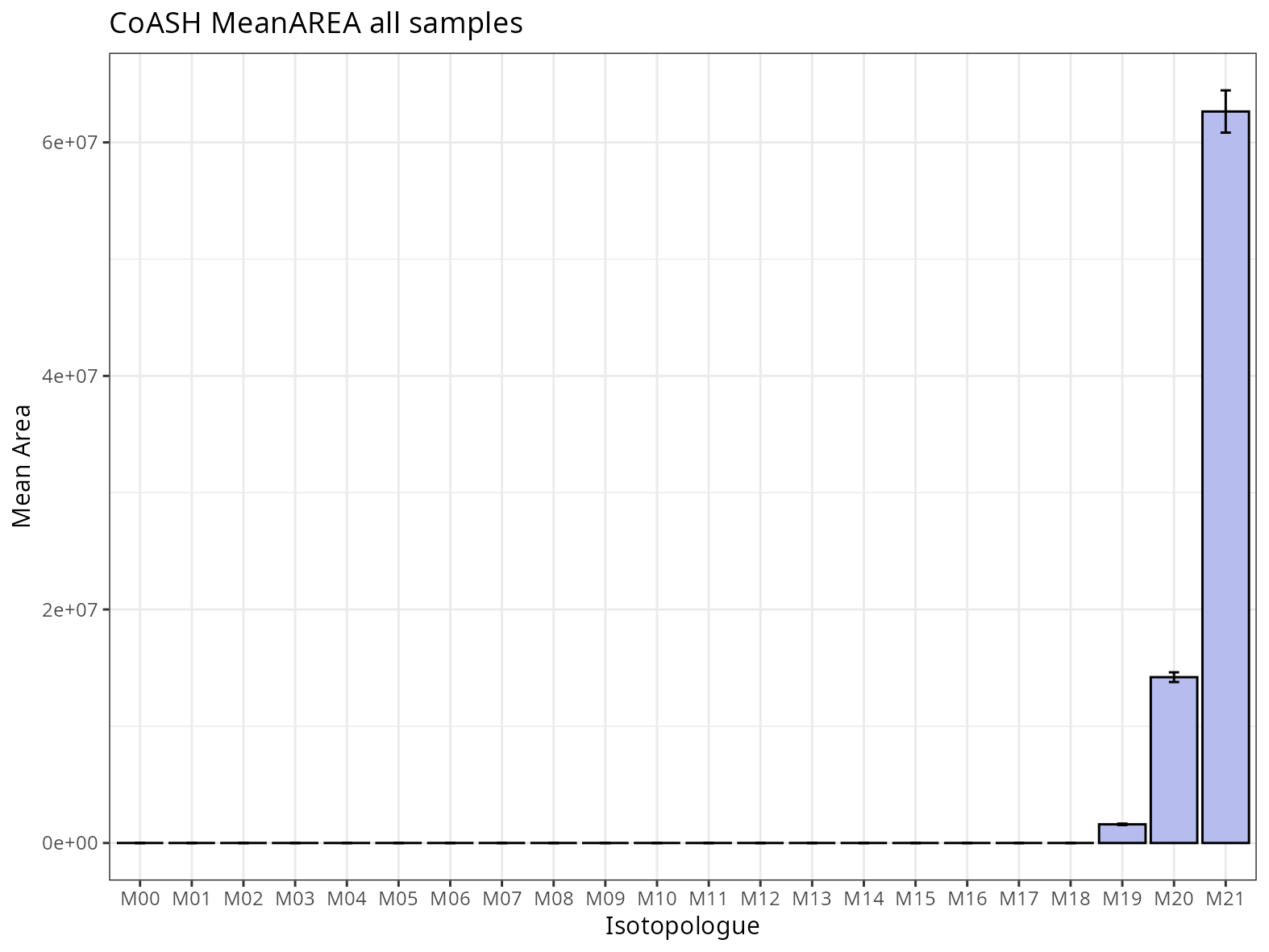

### AREA_NoClass_mMalonylCoA_SuccinylCoA.png

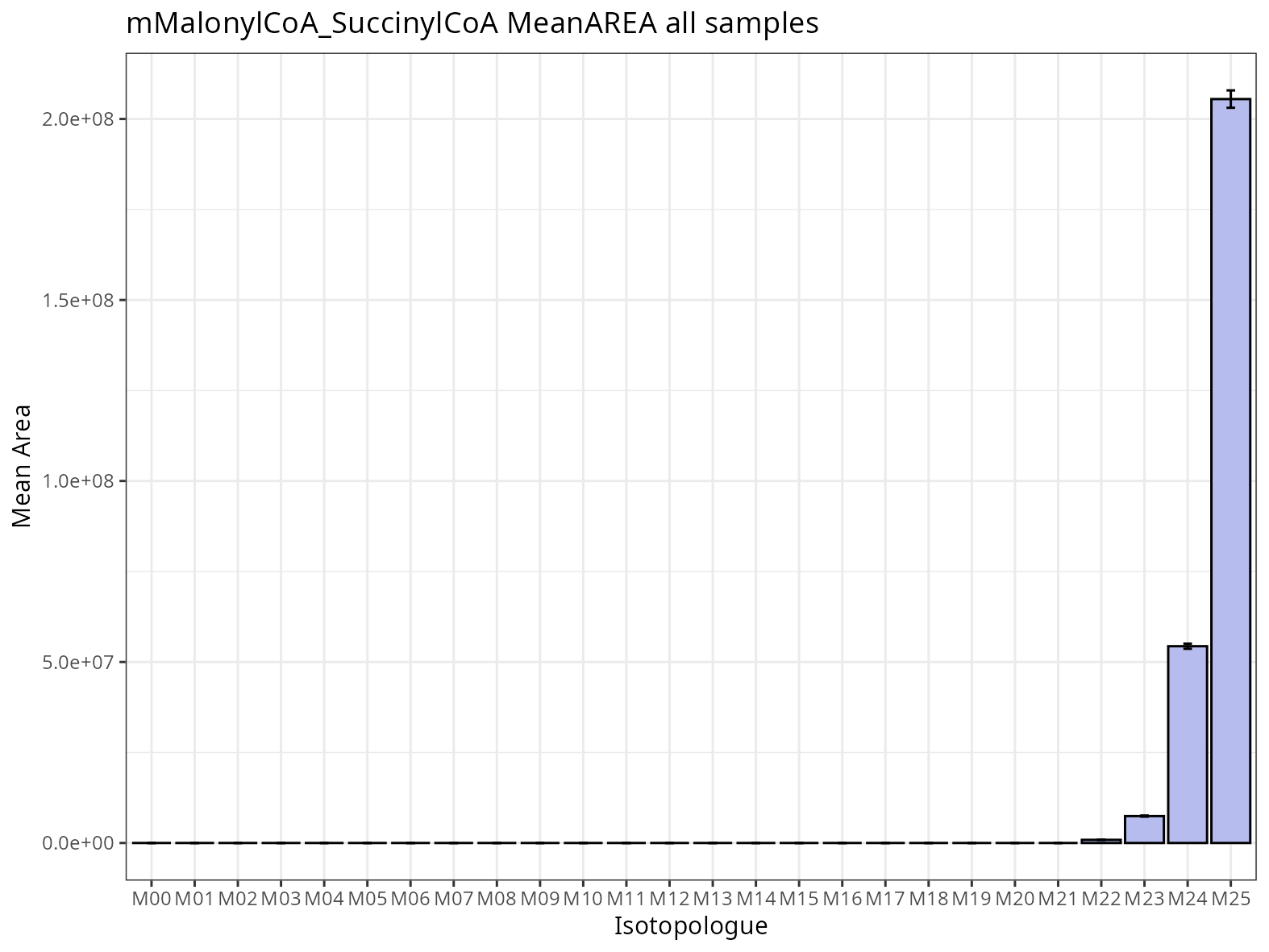

### AREA_NoClass_PropCoA.png

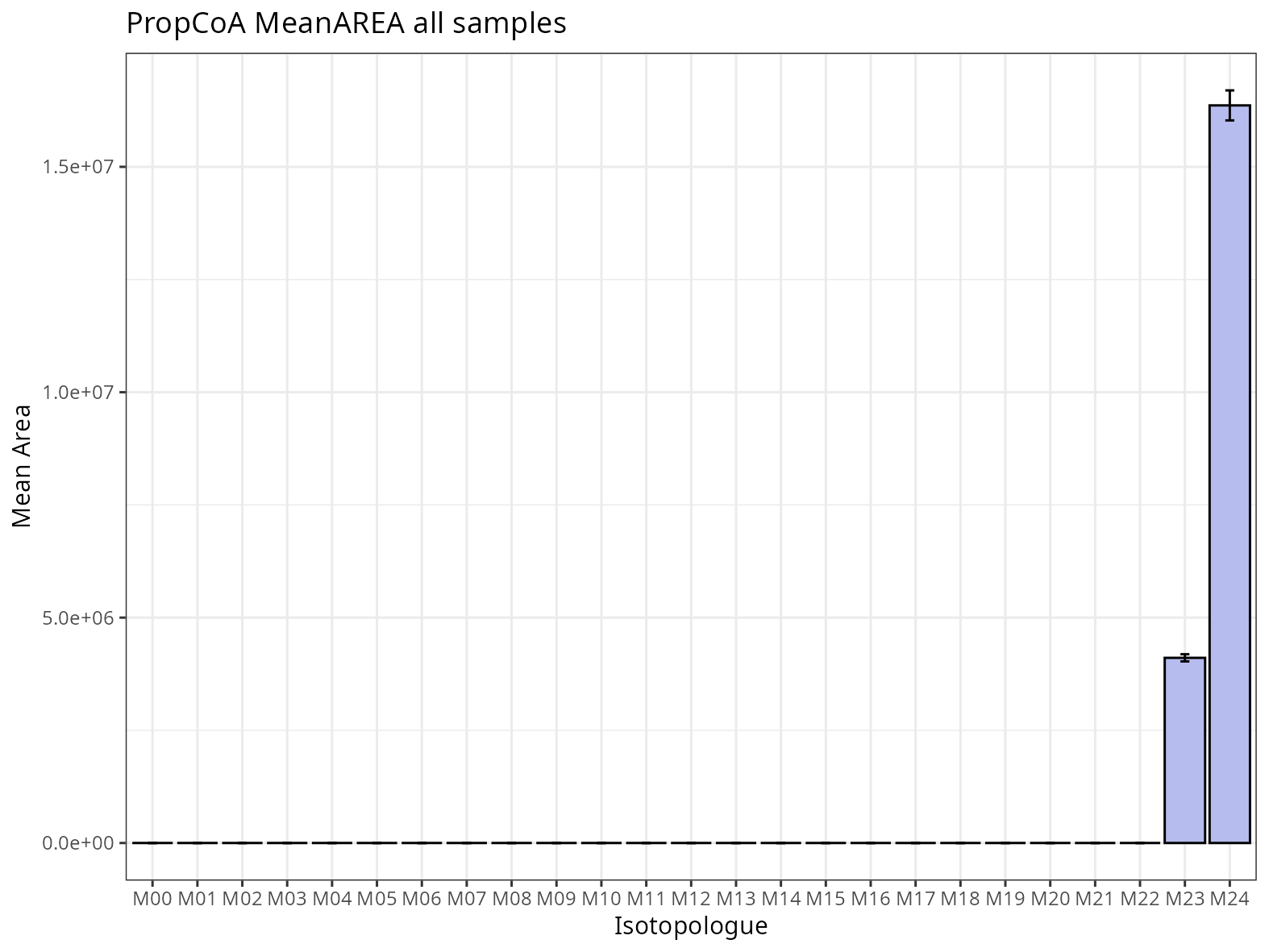

### AREA_Polyamines_Cadaverine.png

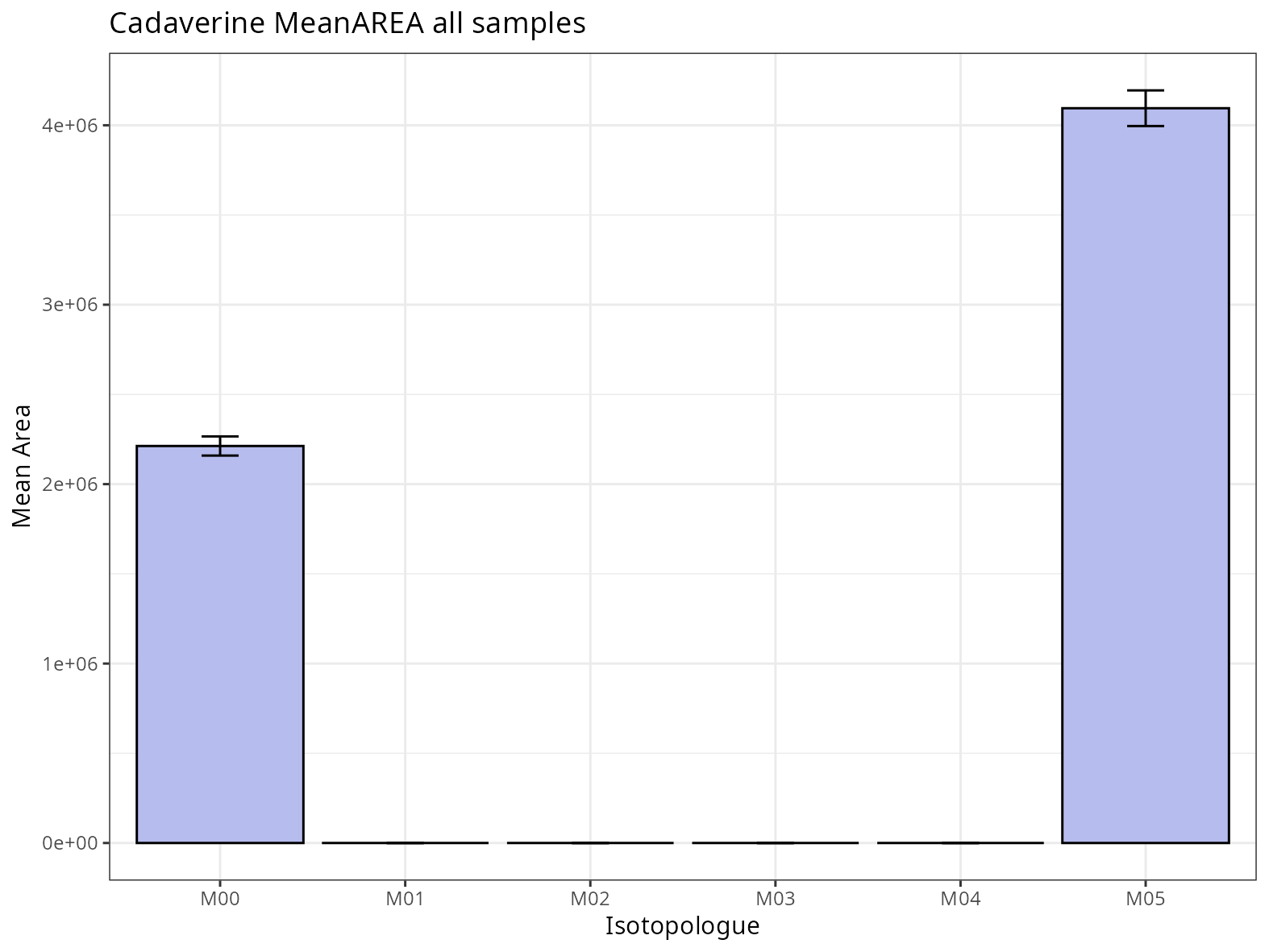

### AREA_Polyamines_Putrescine.png

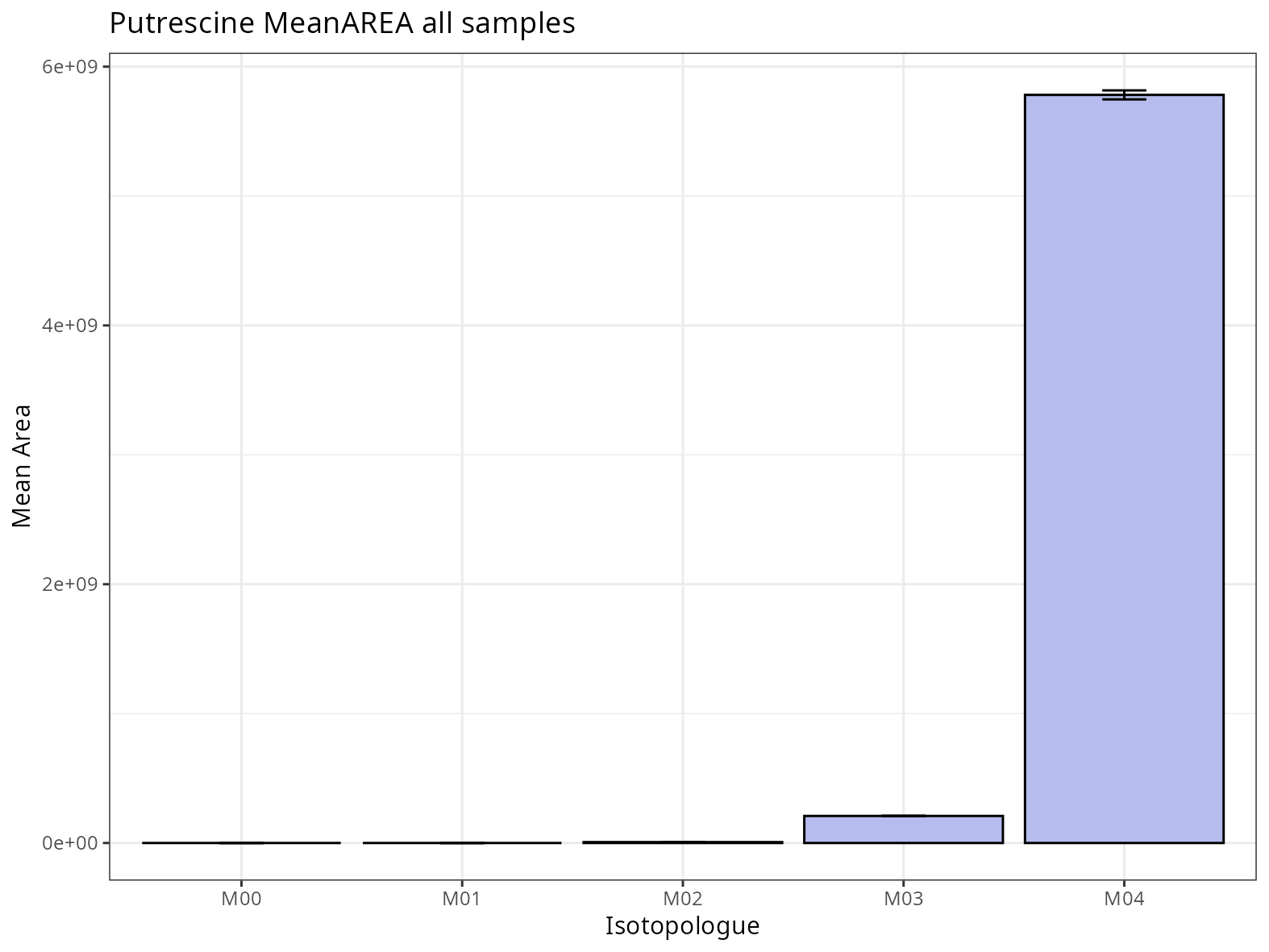

### AREA_SAO_CisAco.png

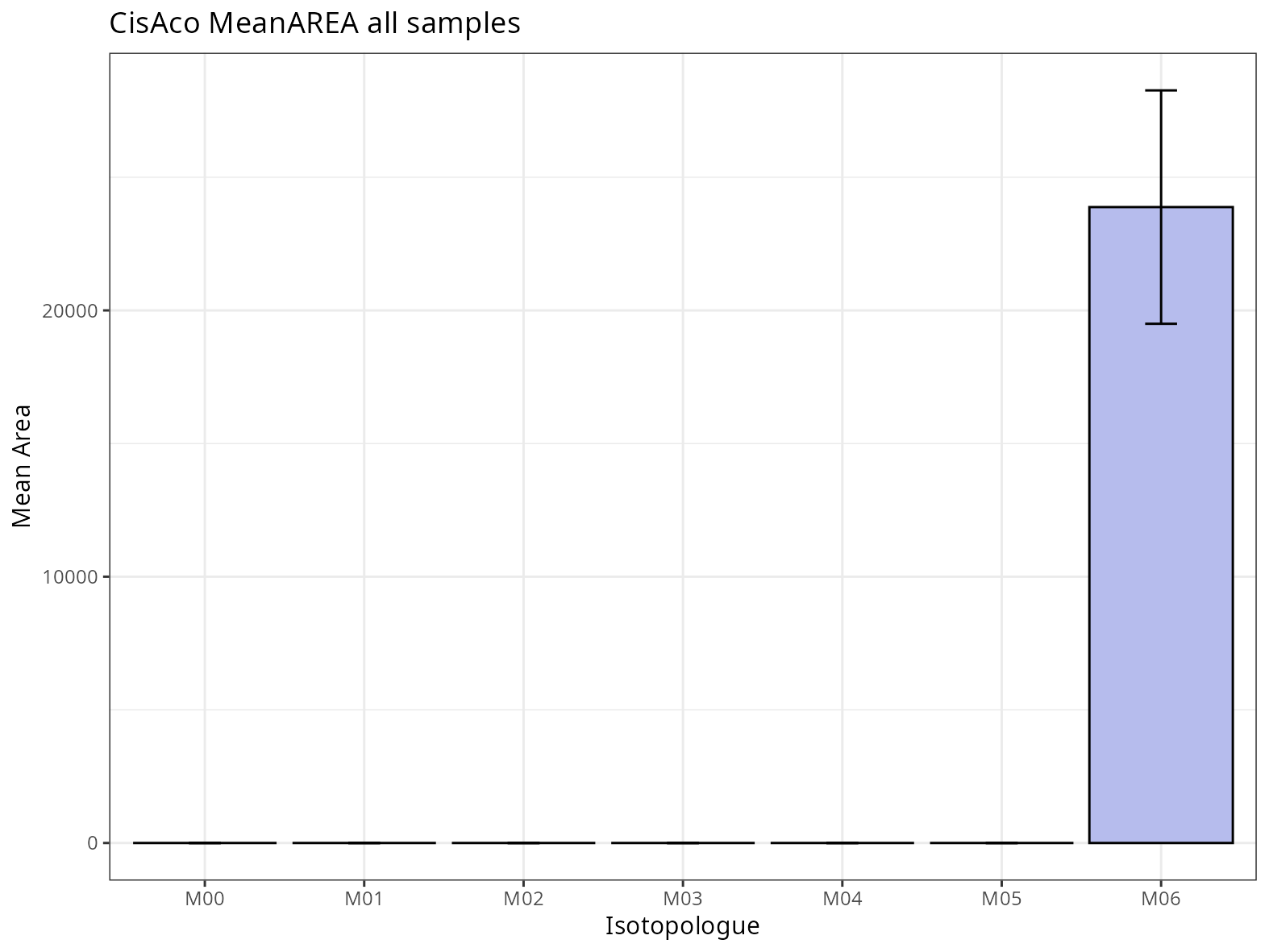

### AREA_SCP_Glc6P.png

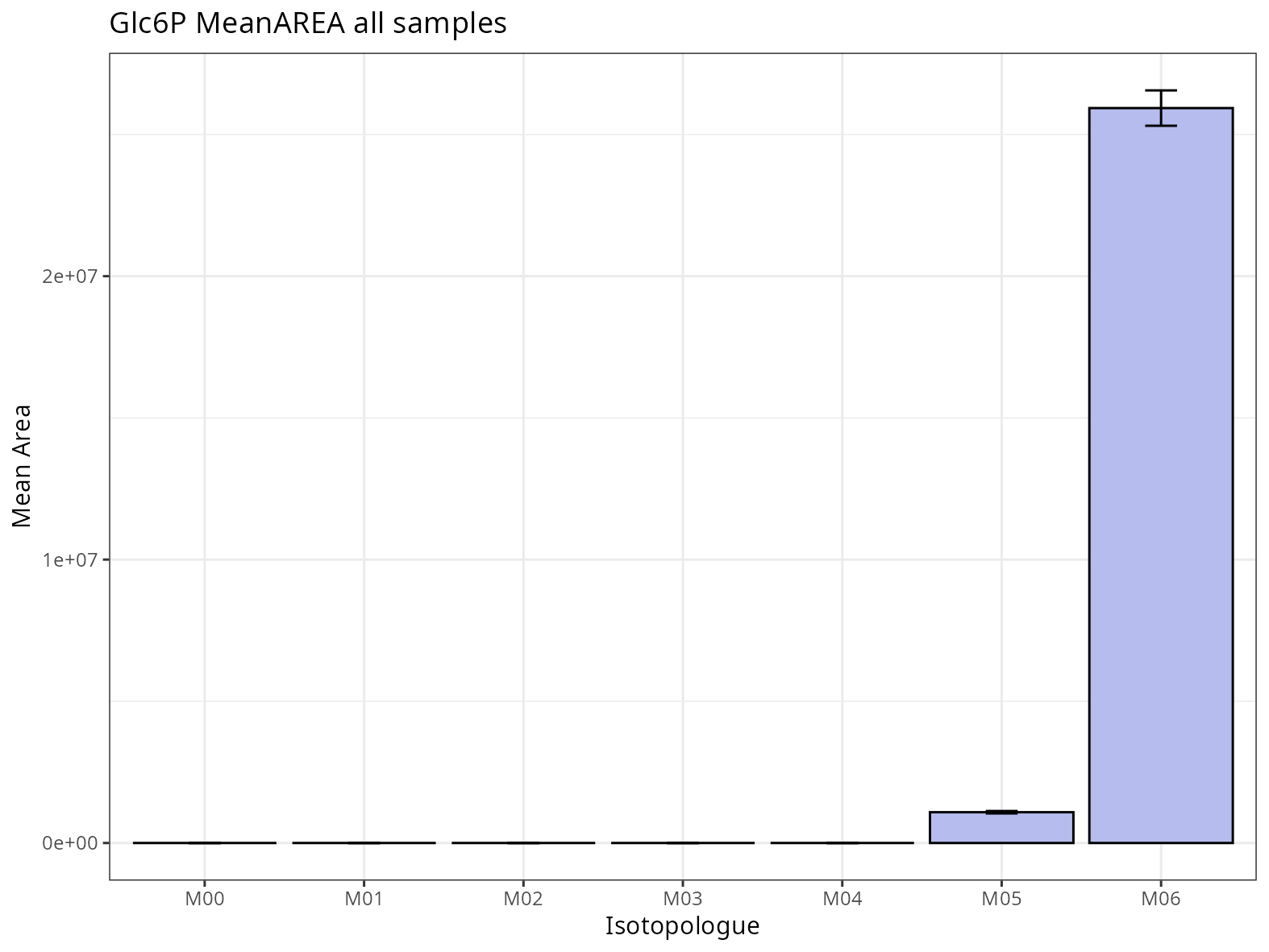

### AREA_SCP_PSer.png

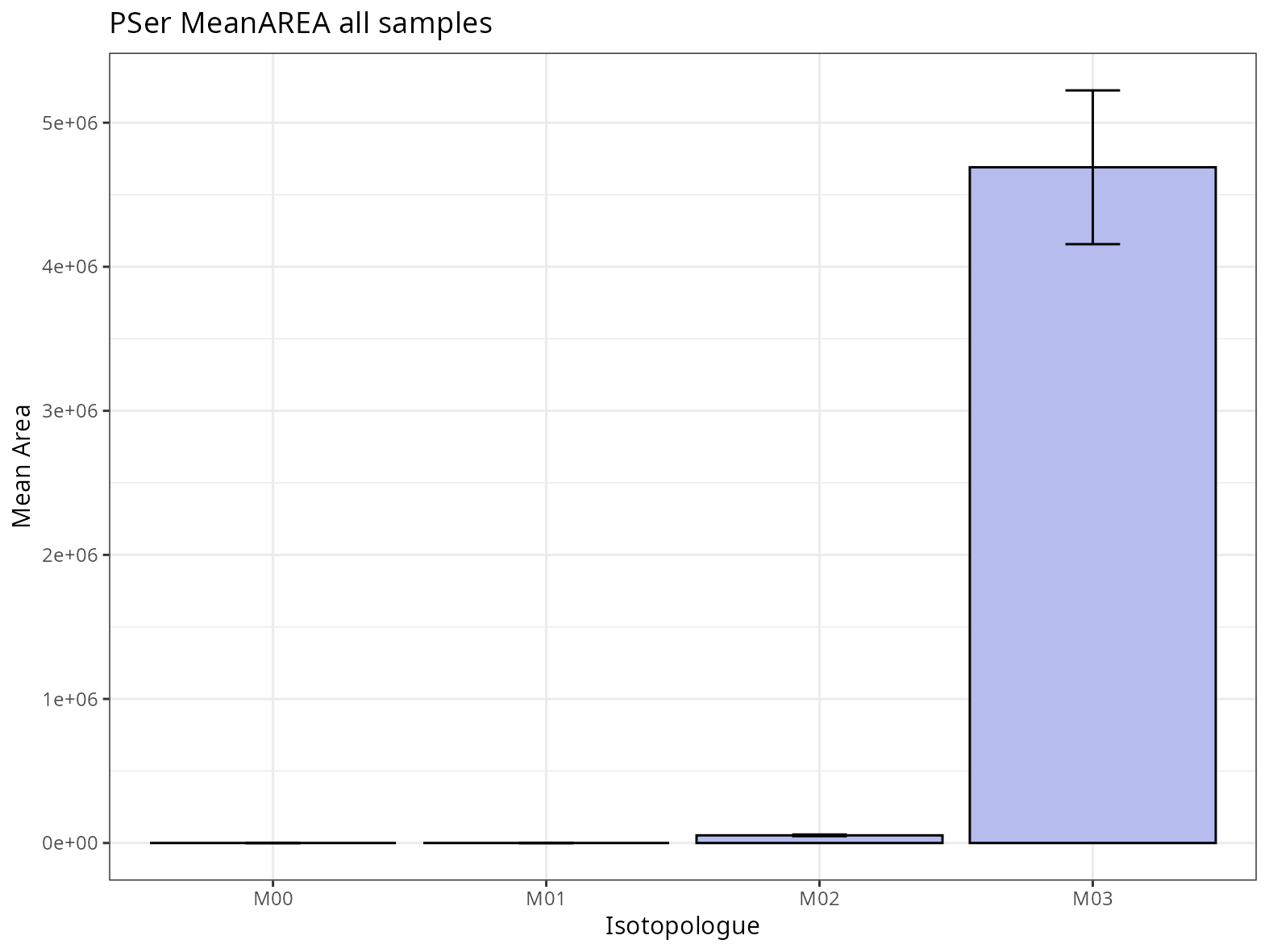

### AREA_SN_GMP.png

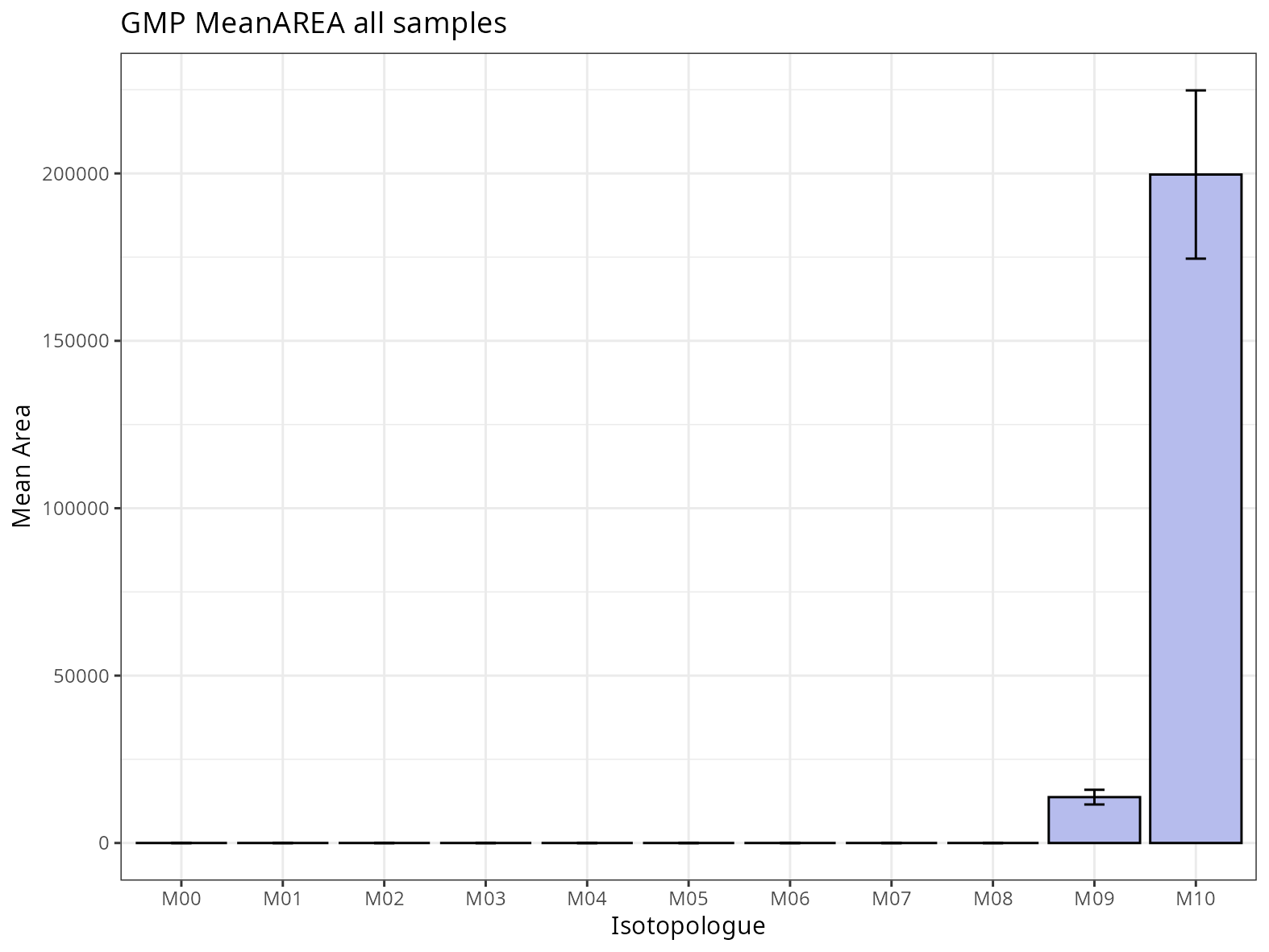

### barplot_Area.png

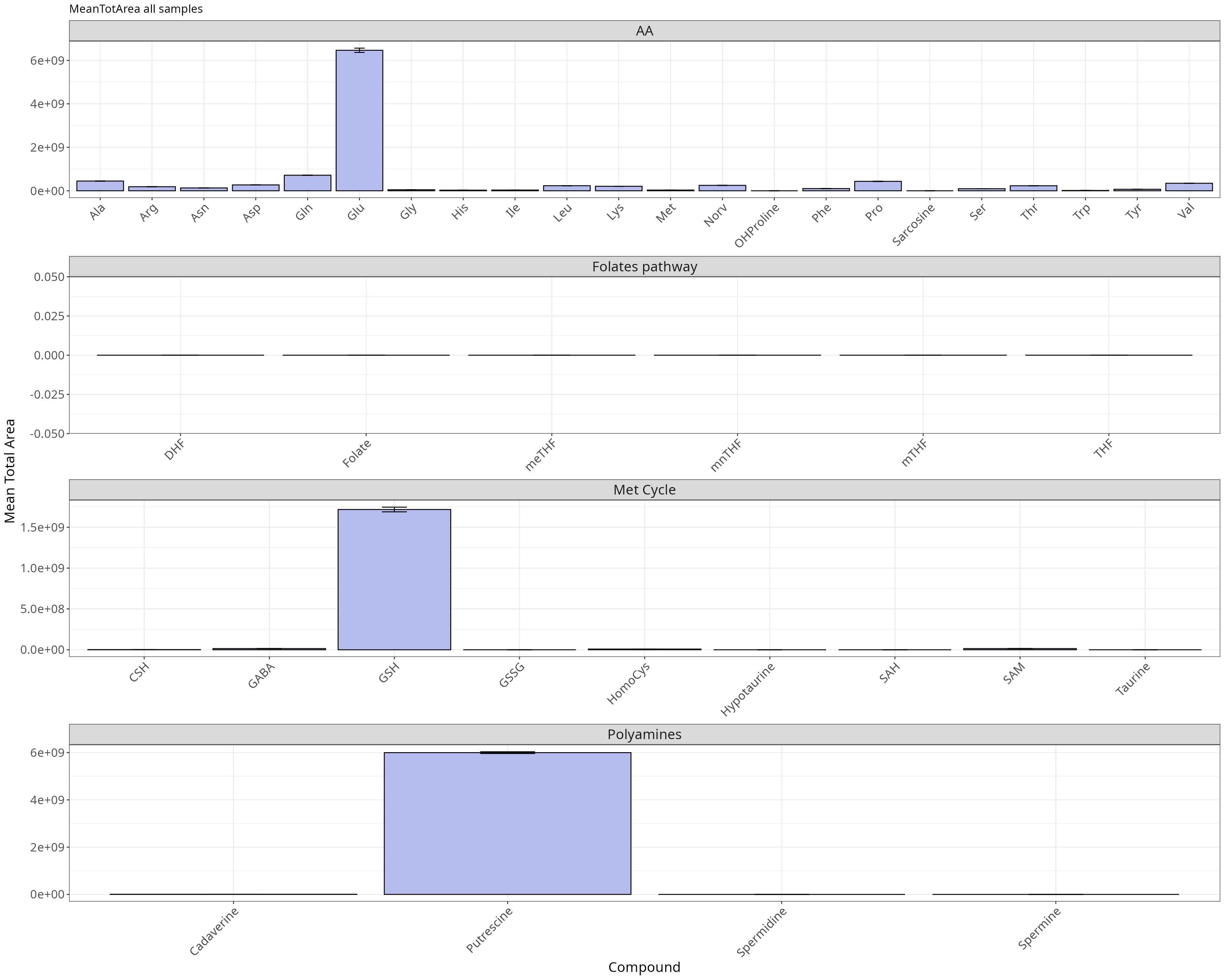

### barplot_Area.png

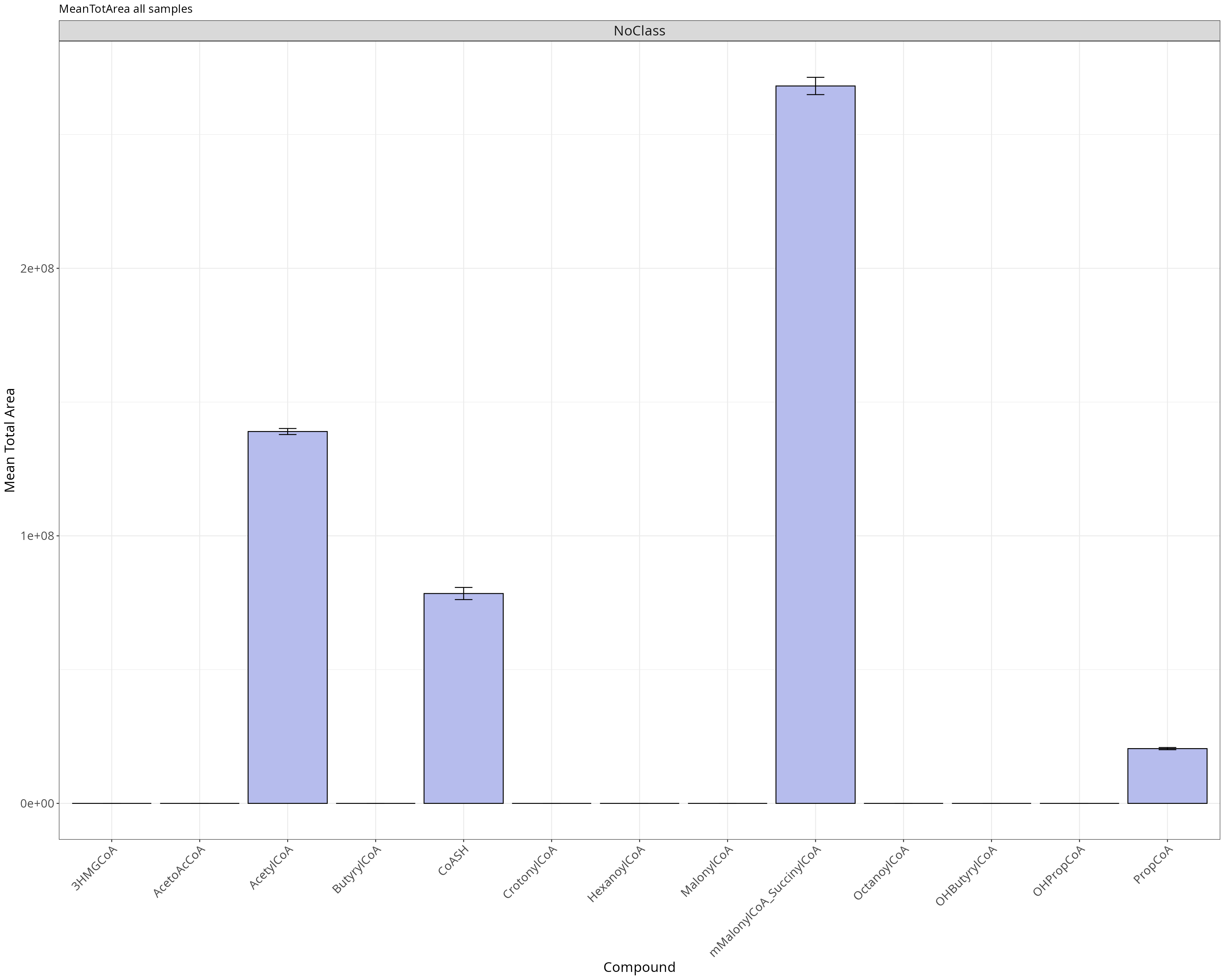

### barplot_EnrC13.png

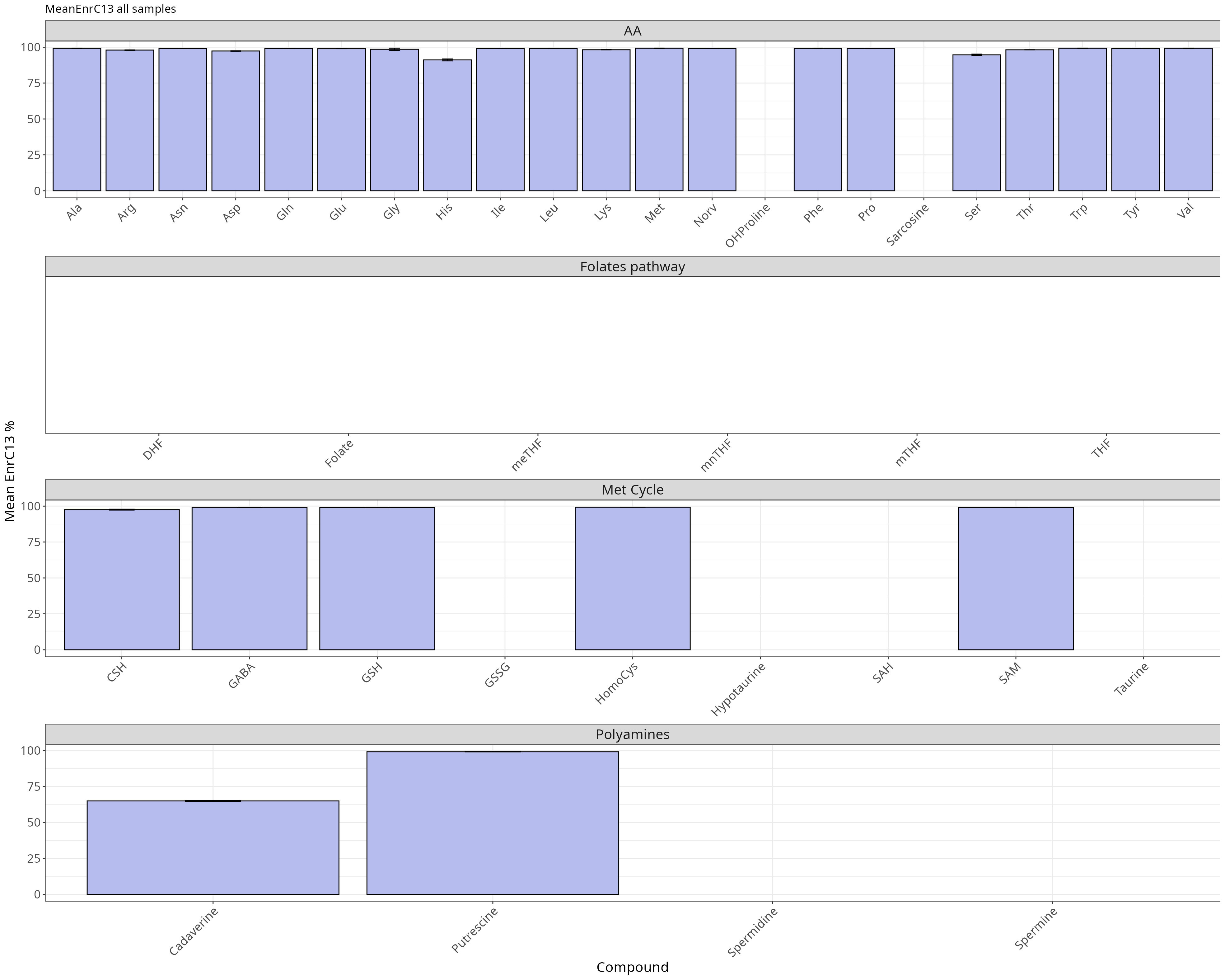

### barplot_EnrC13.png

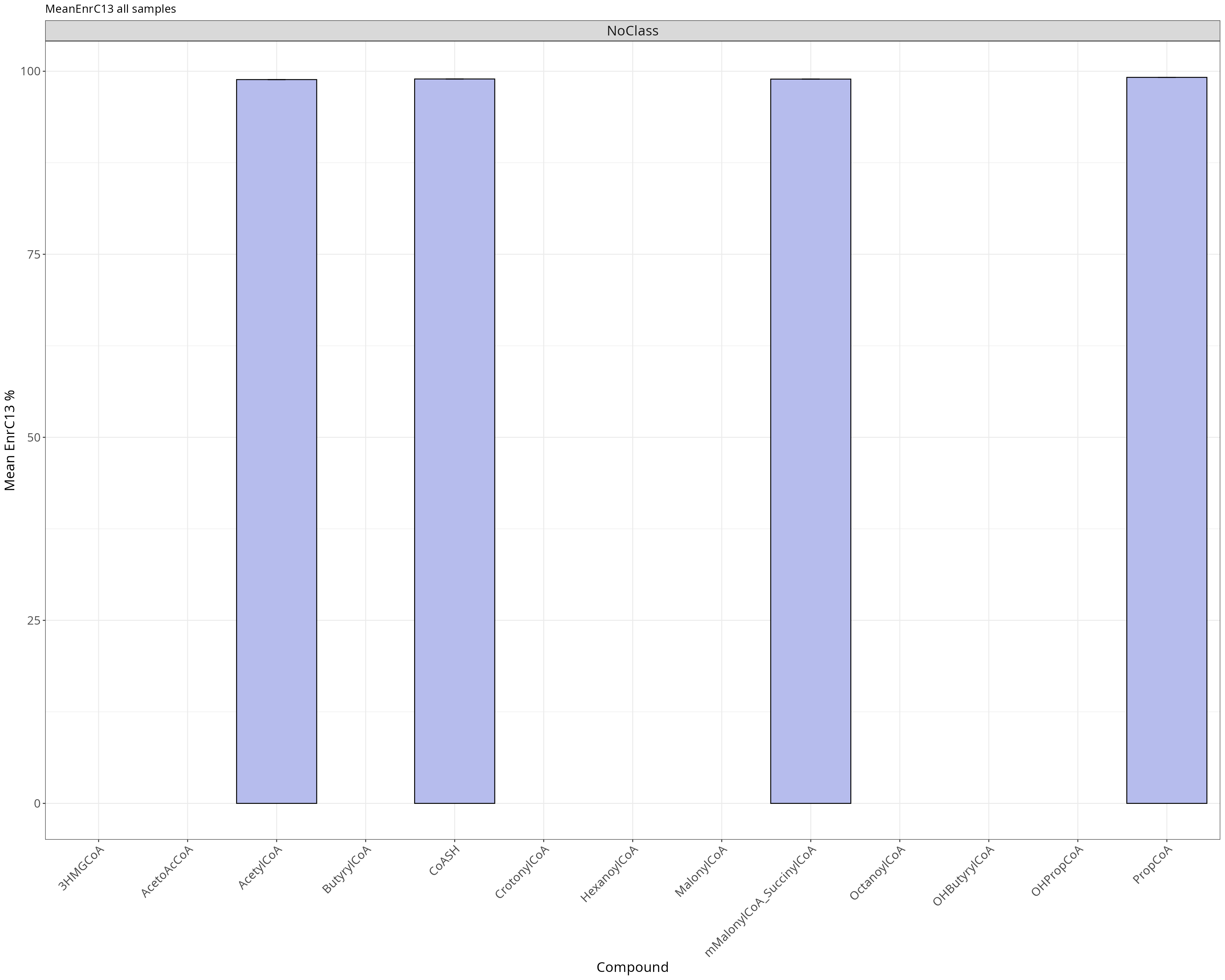

### CID_AA_Ala.png

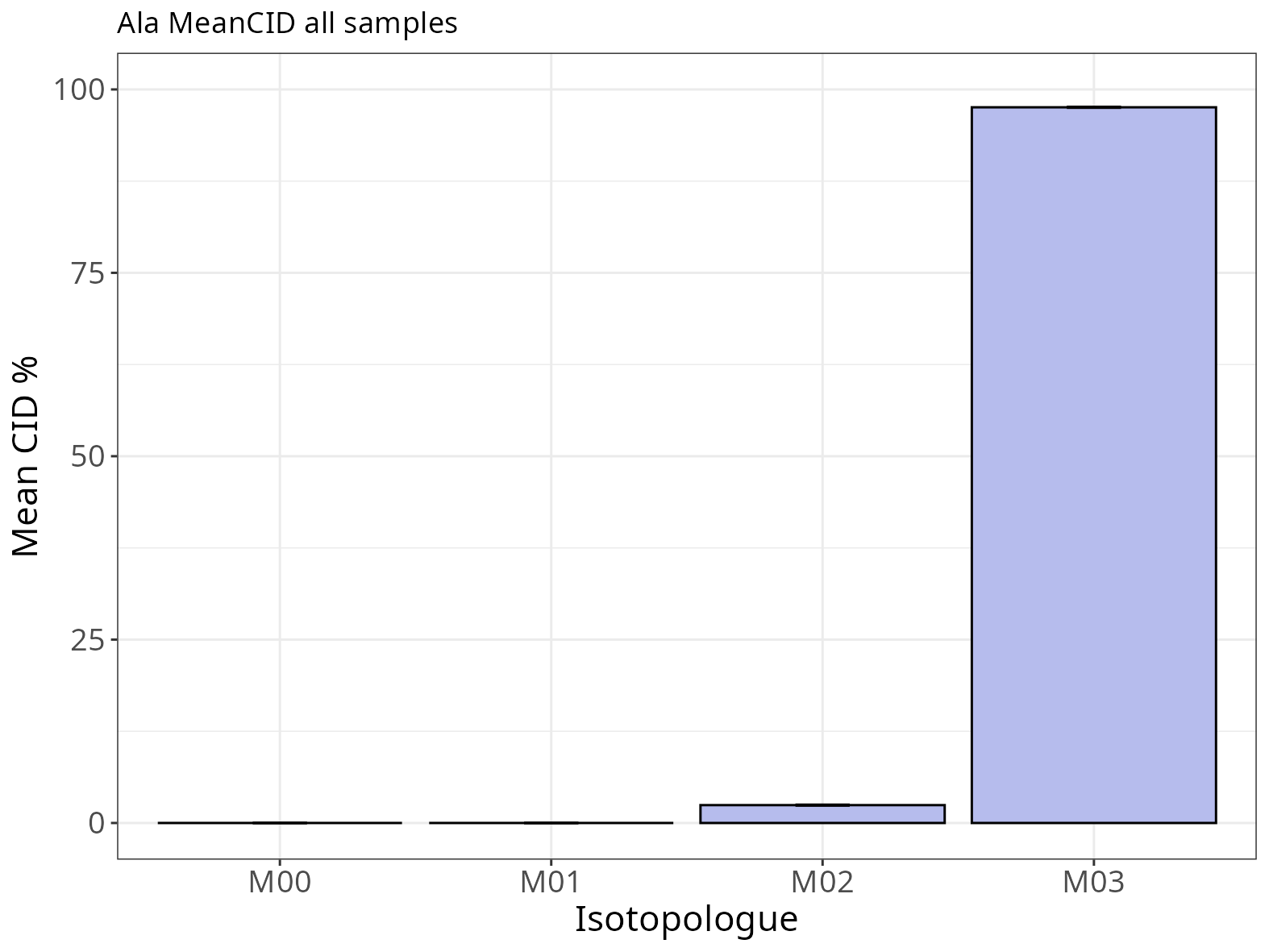

### CID_AA_Arg.png

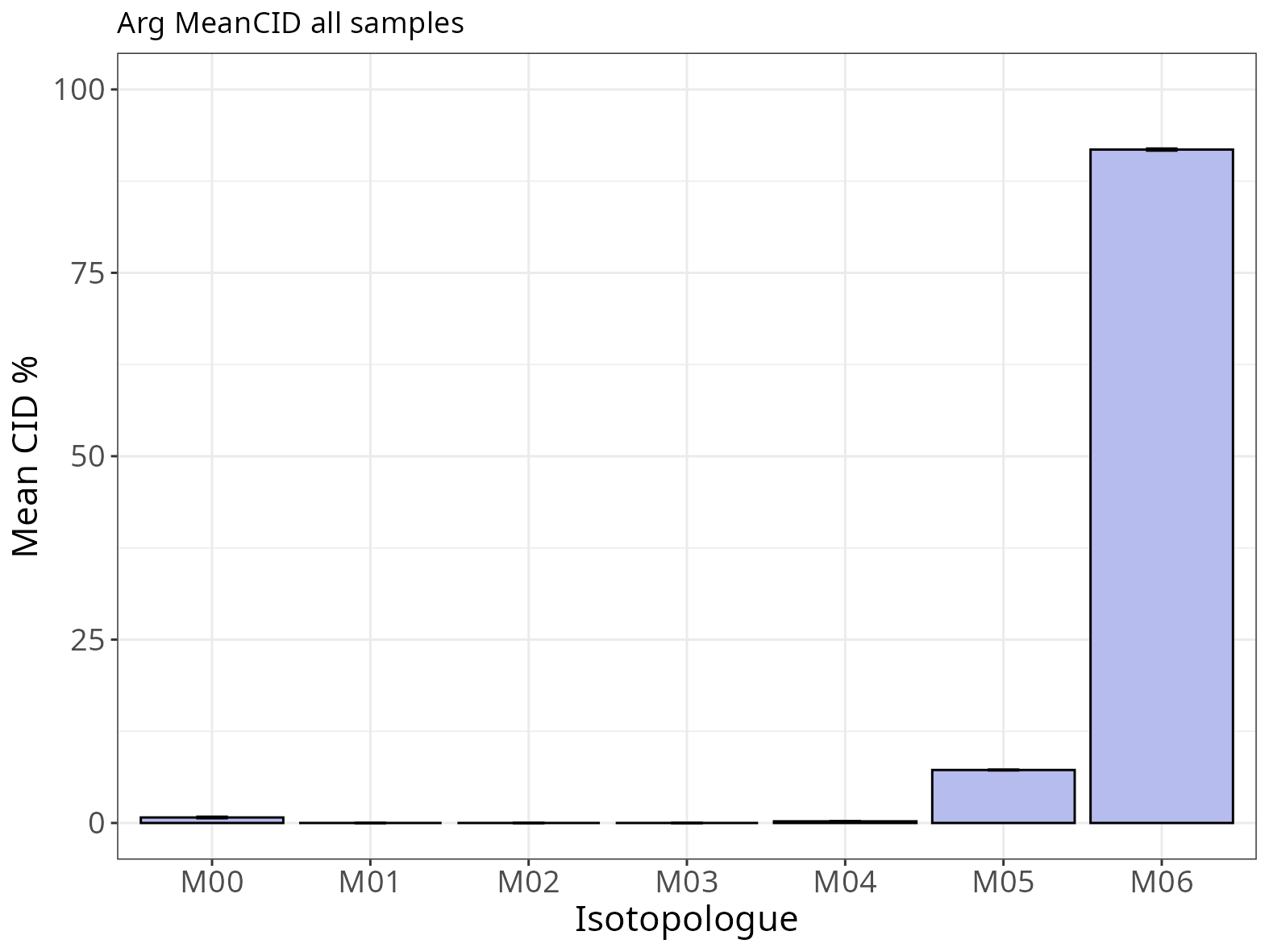

### CID_AA_Asn.png

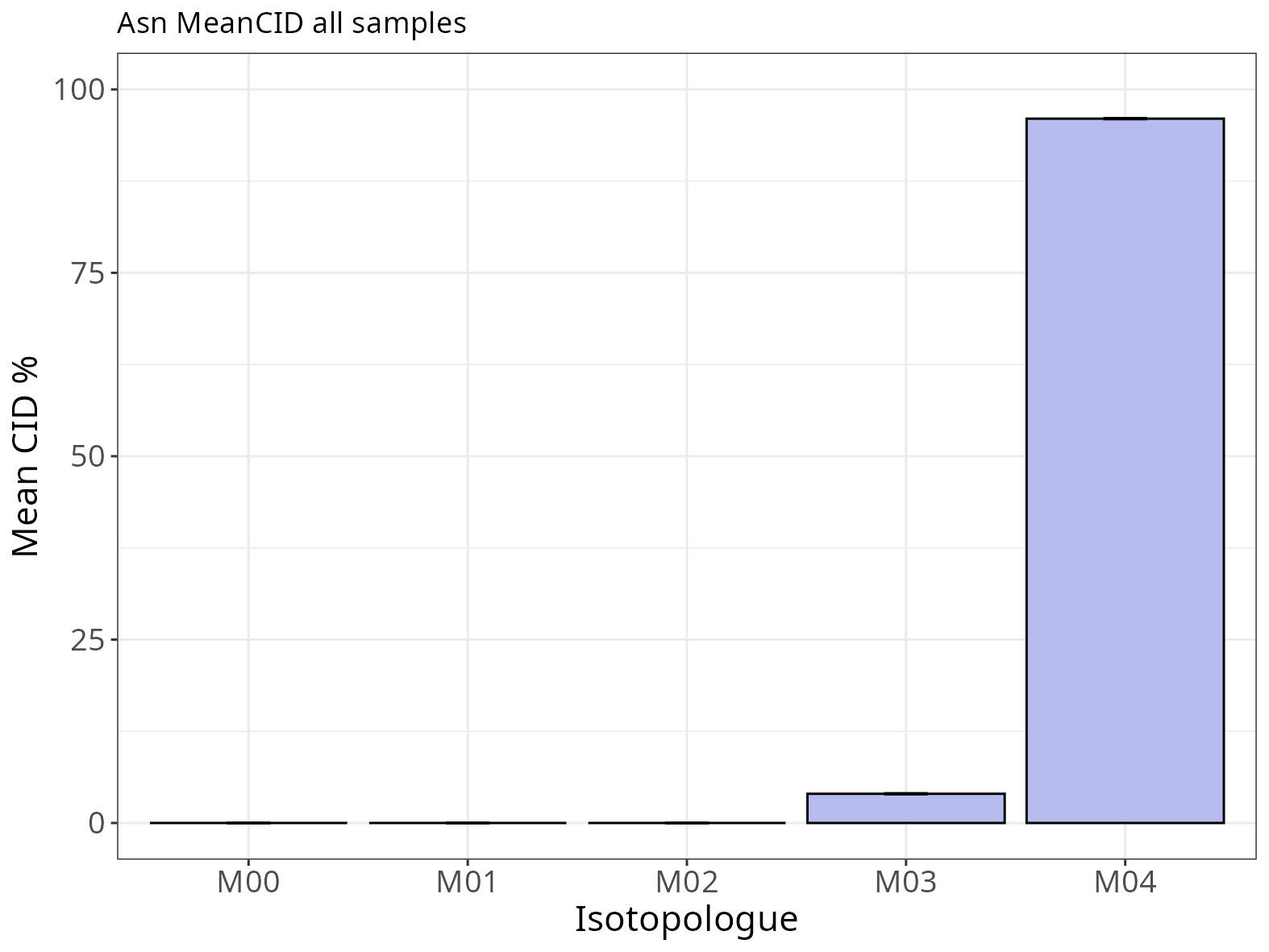

### CID_AA_Asp.png

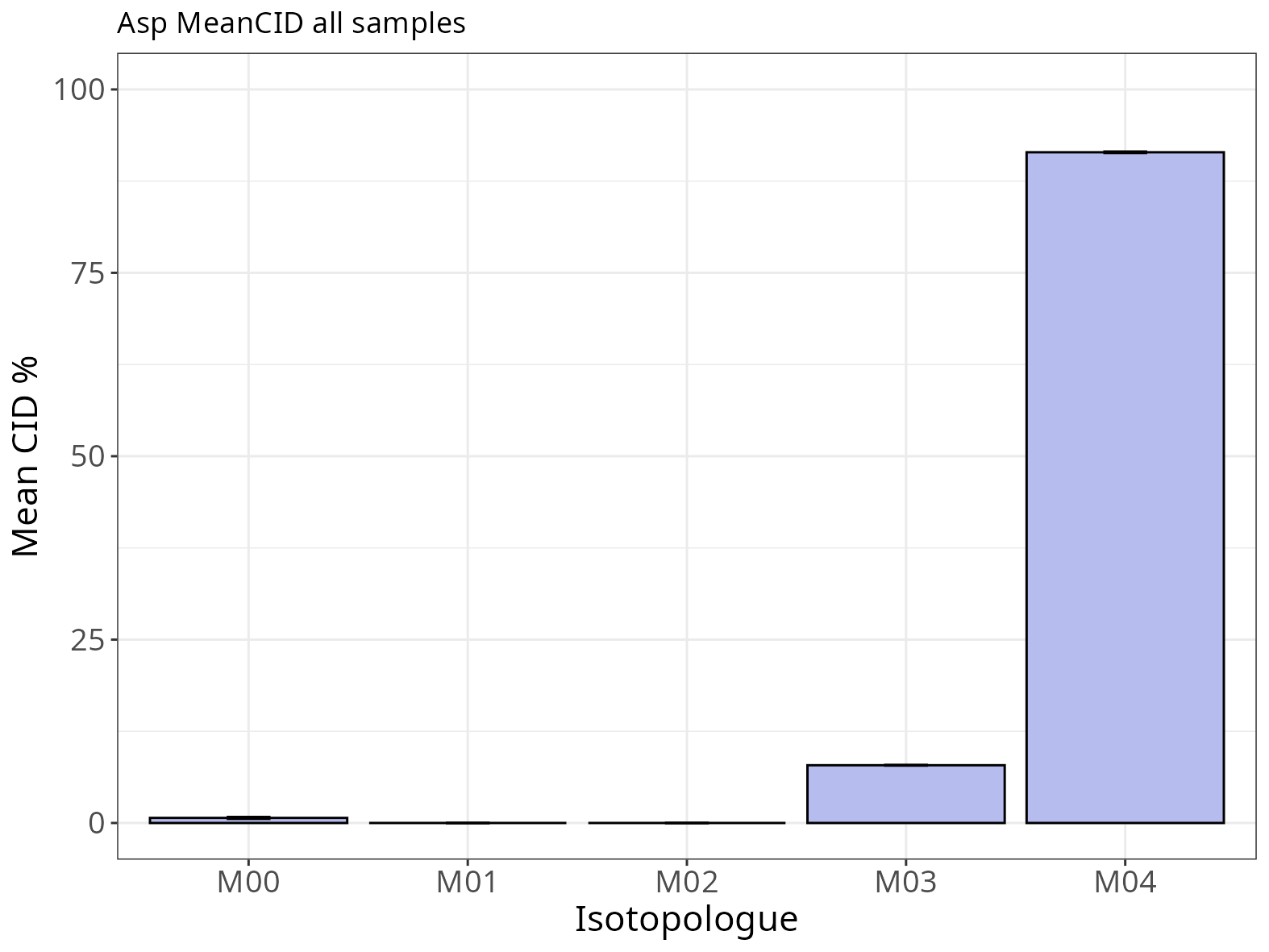

### CID_AA_Gln.png

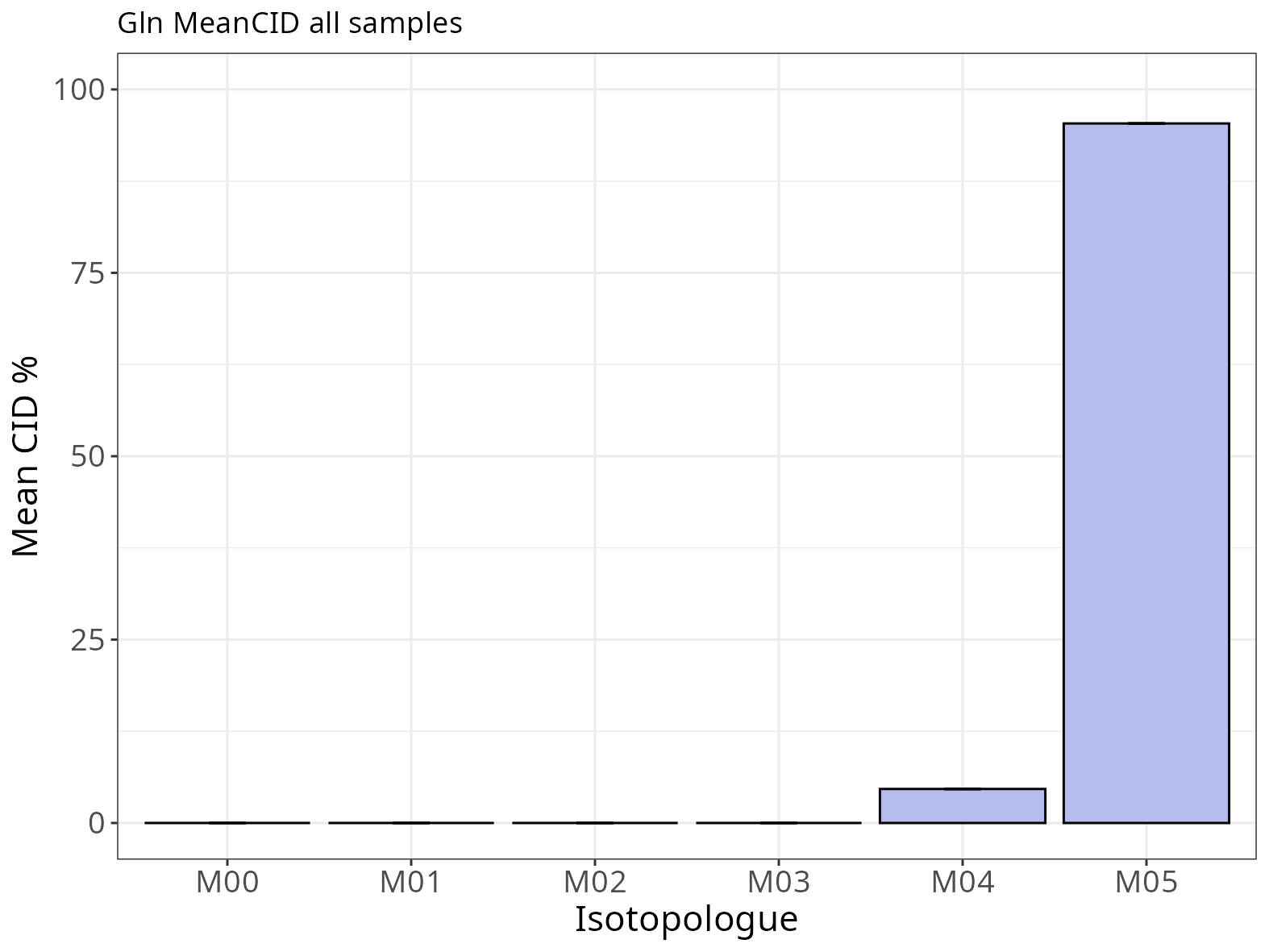

### CID_AA_Glu.png

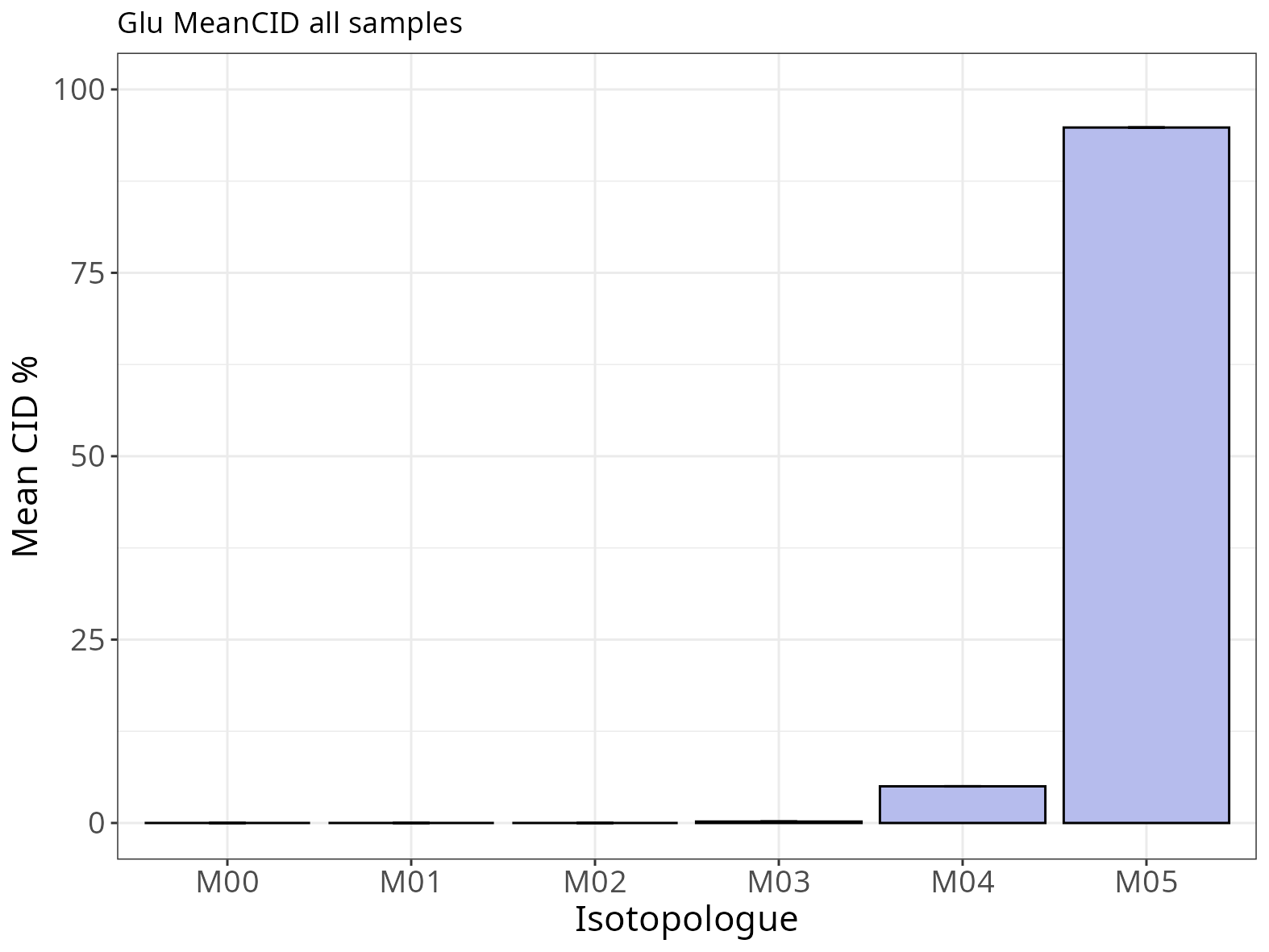

### CID_AA_Gly.png

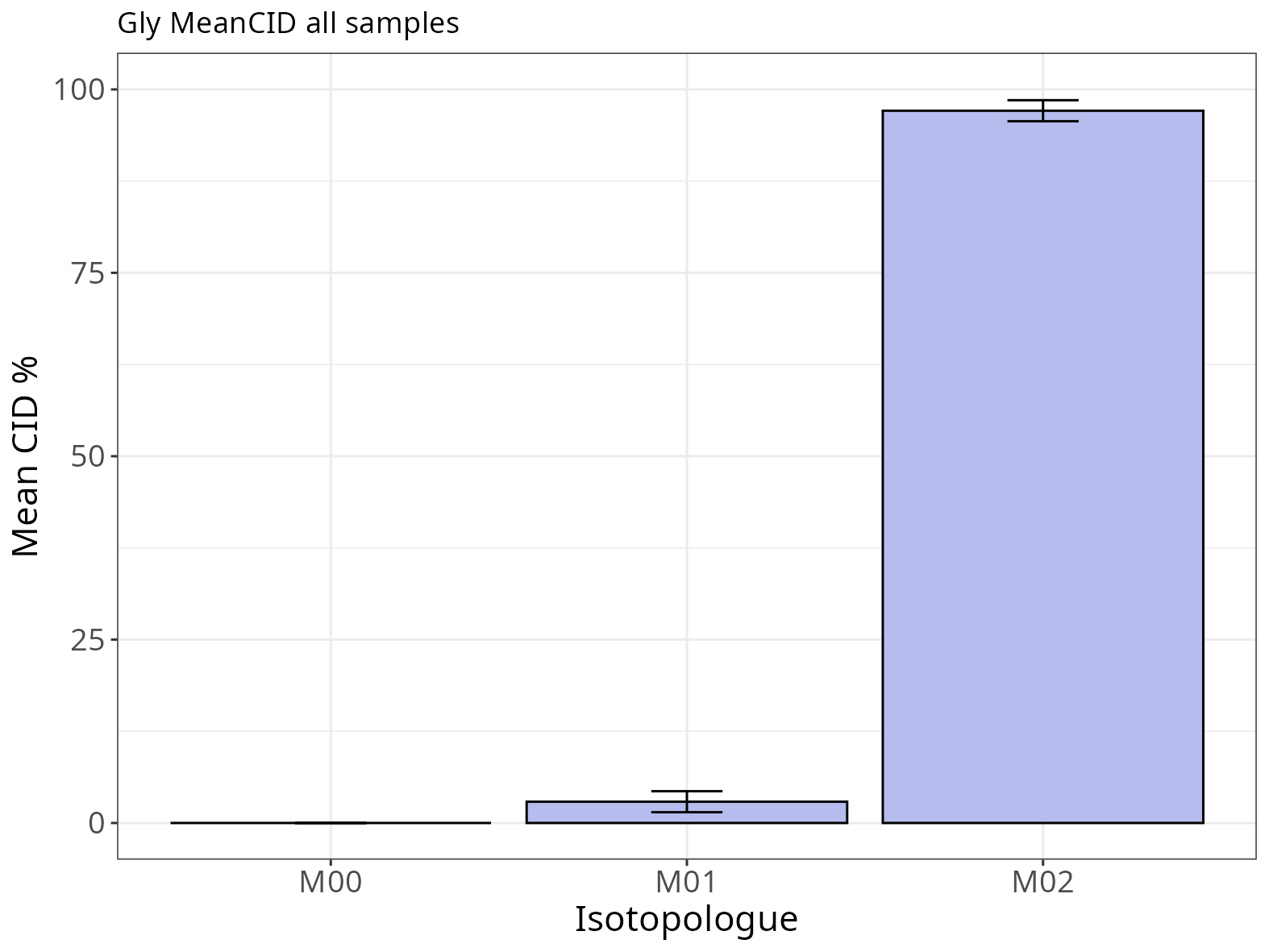

### CID_AA_His.png

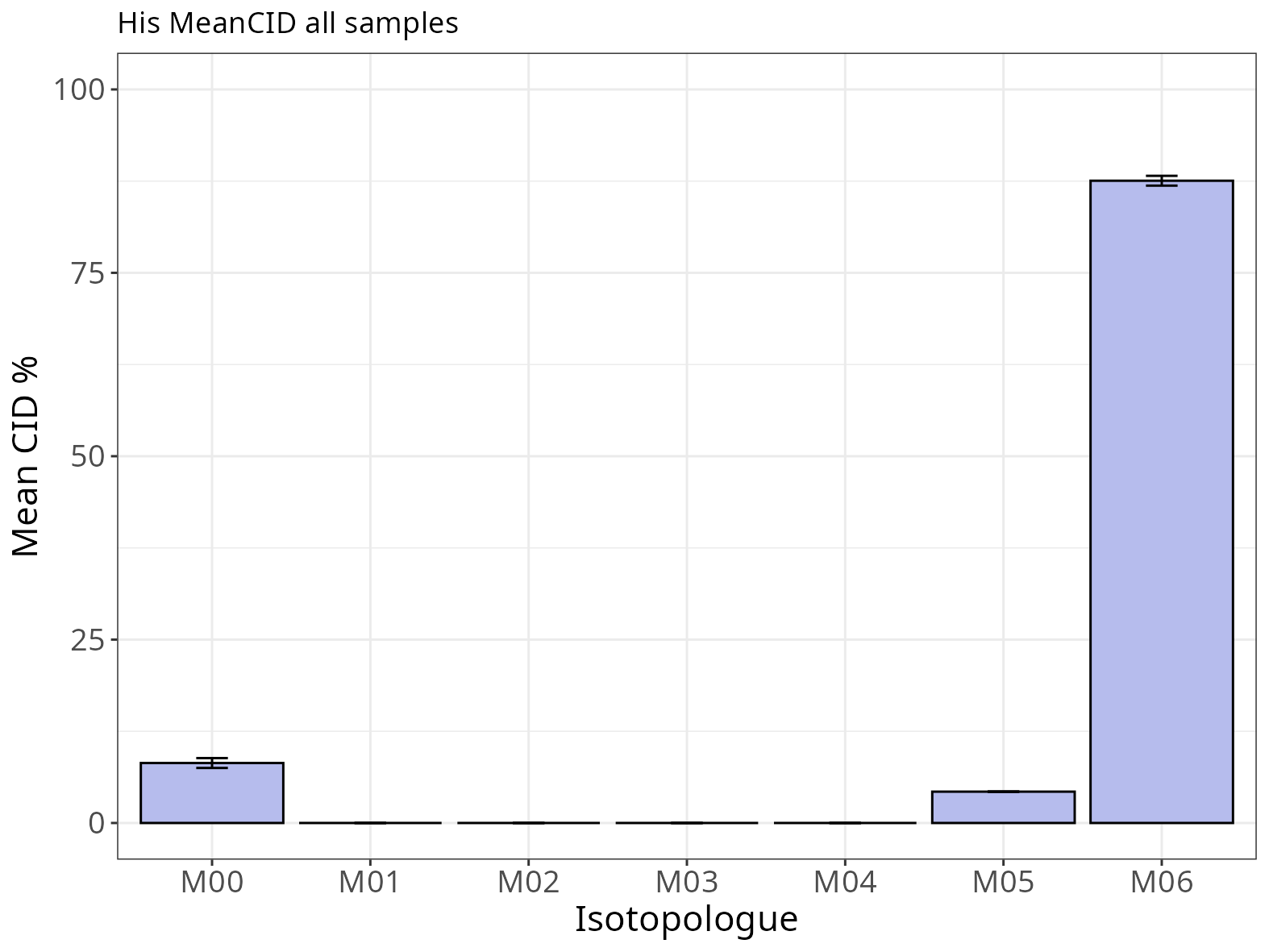

### CID_AA_Ile.png

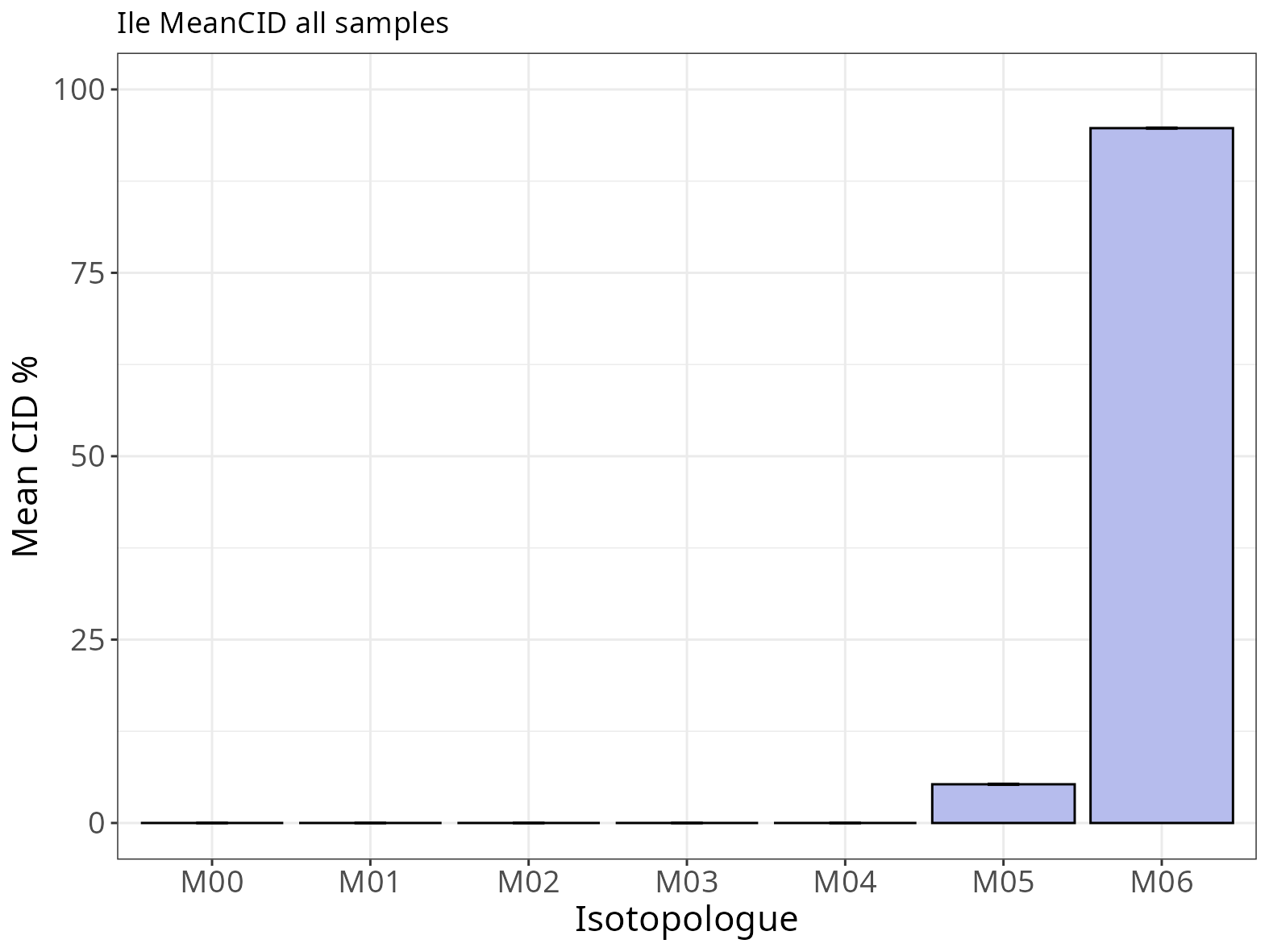

### CID_AA_Leu.png

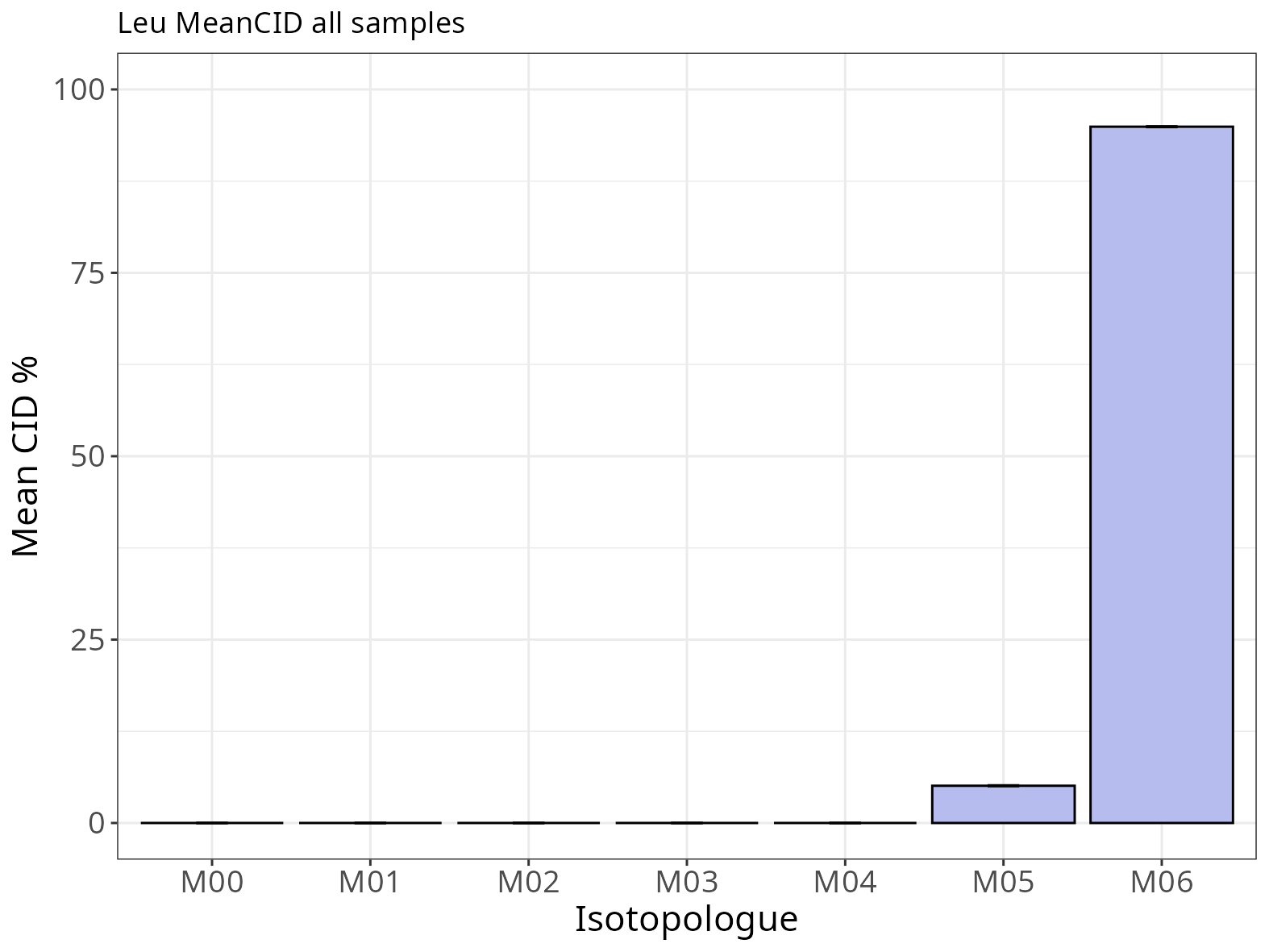

### CID_AA_Lys.png

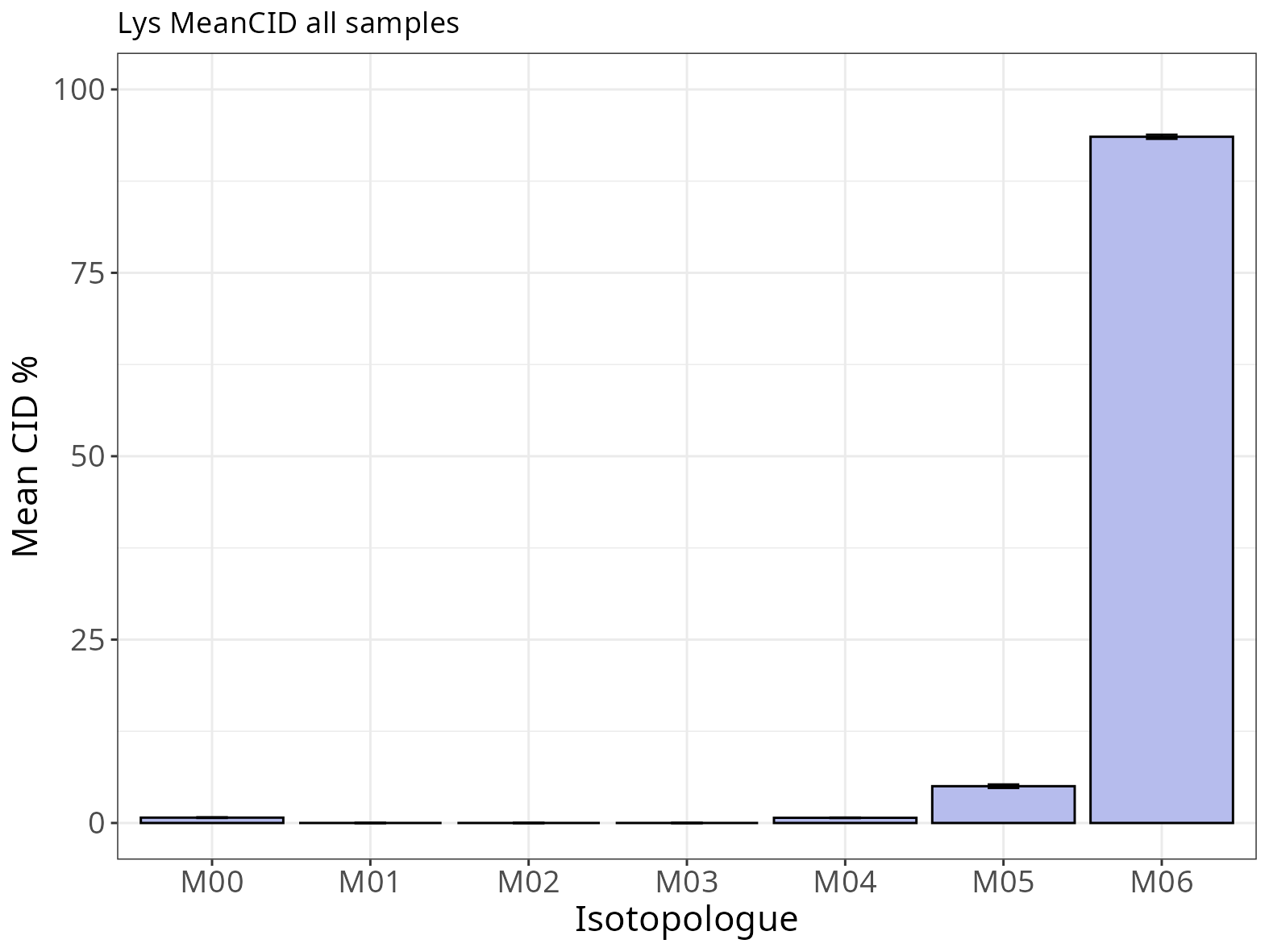

### CID_AA_Met.png

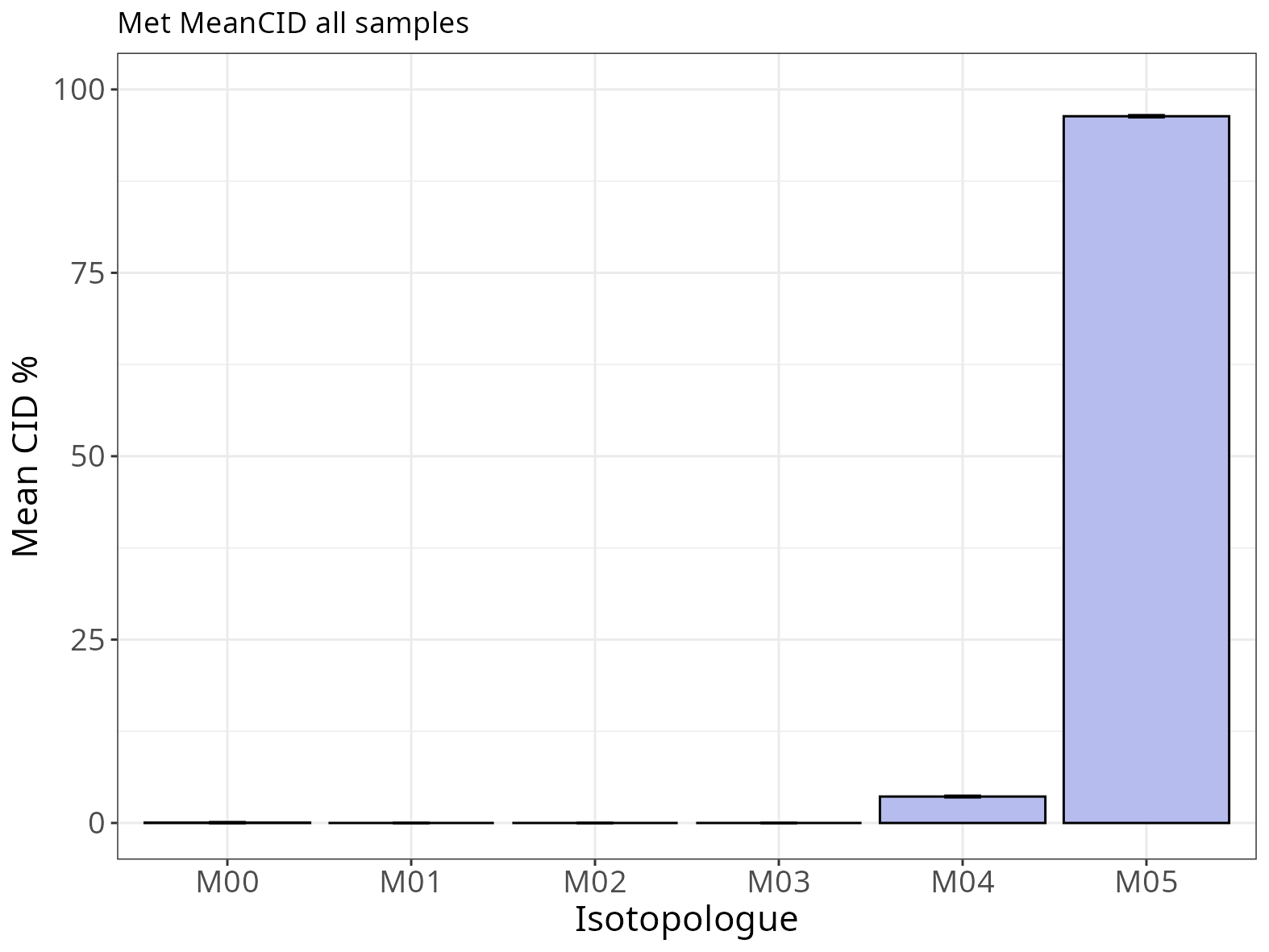

### CID_AA_Norv.png

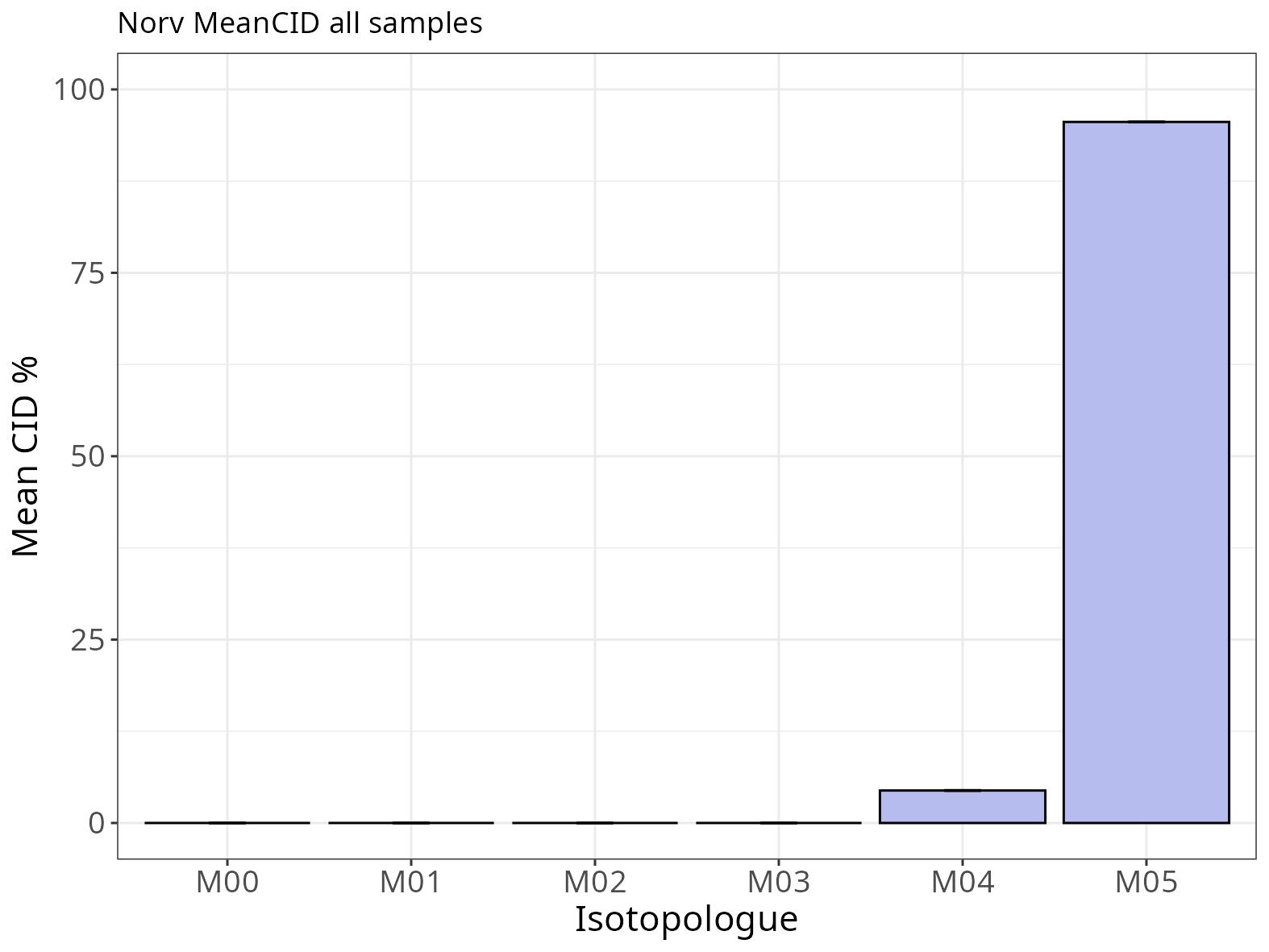

### CID_AA_OHProline.png

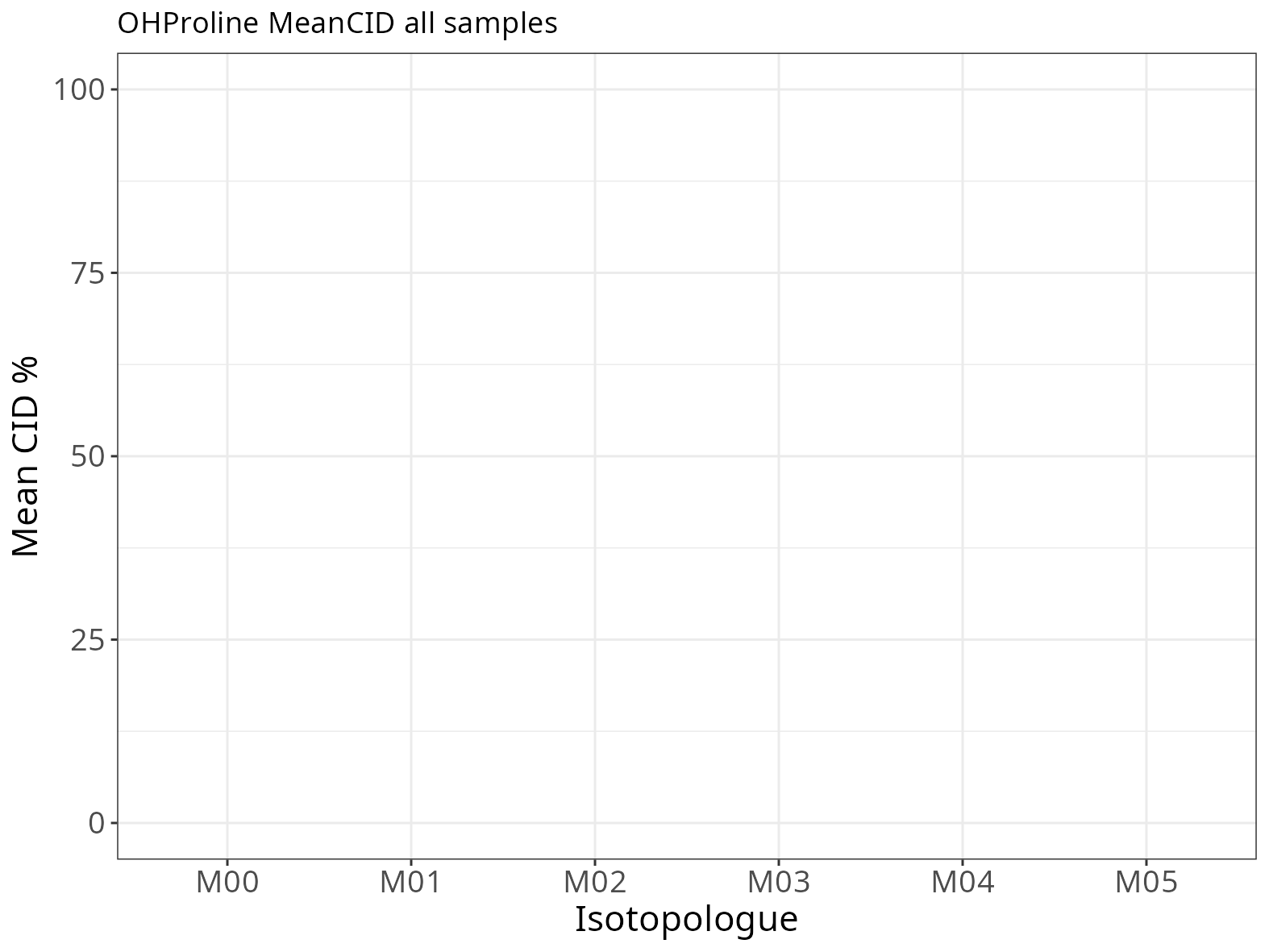

### CID_AA_Phe.png

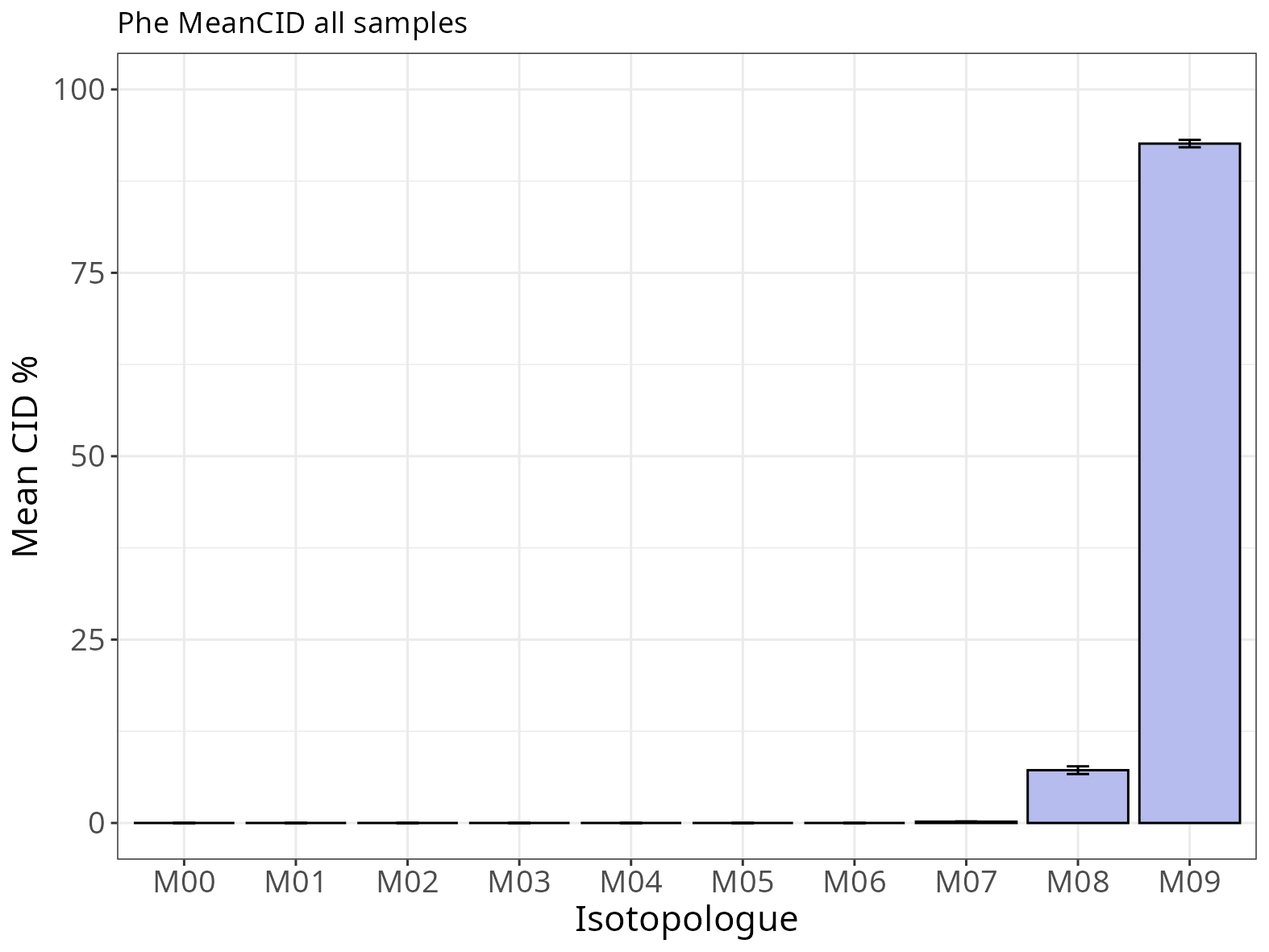

### CID_AA_Pro.png

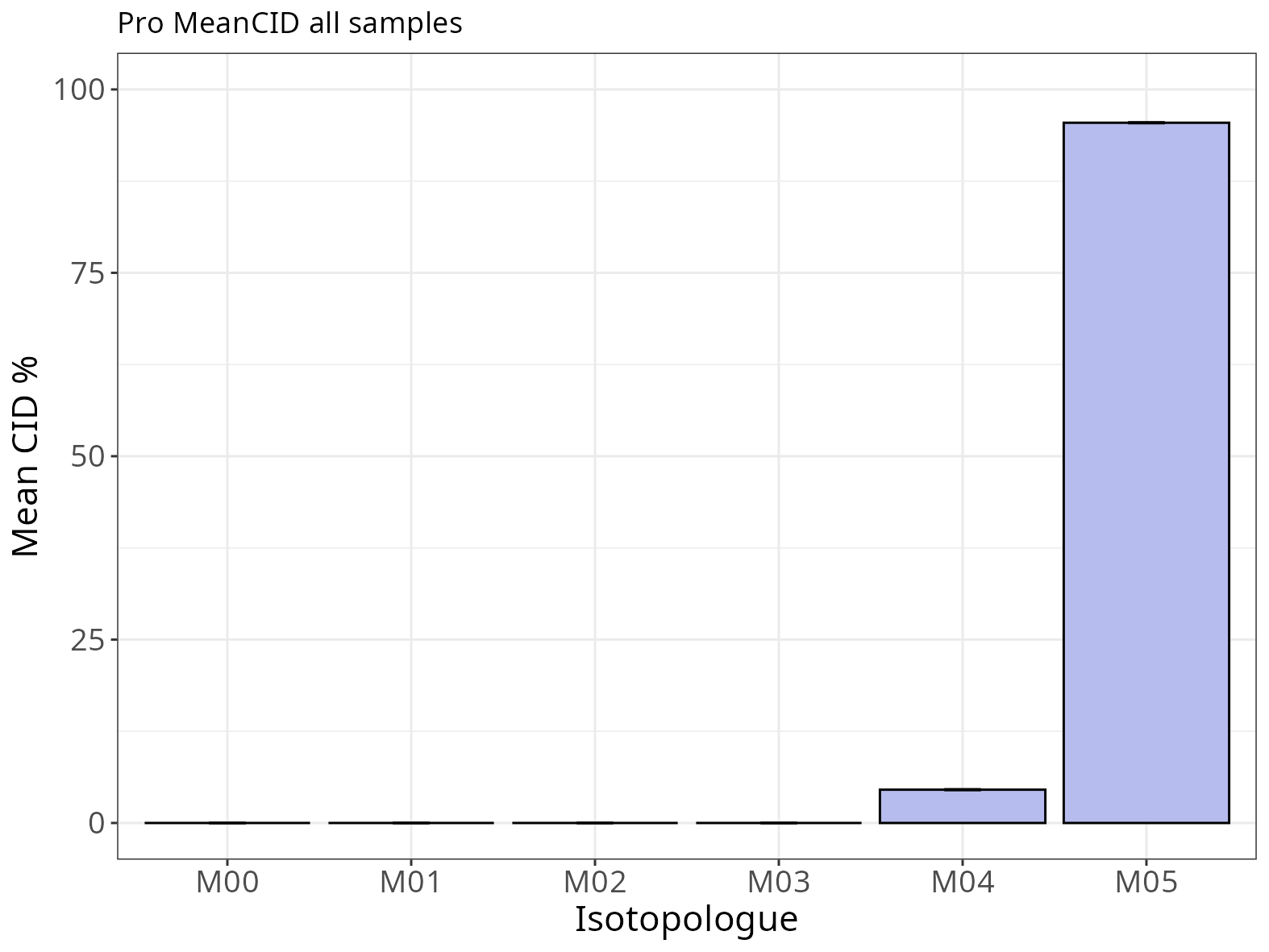

### CID_AA_Ser.png

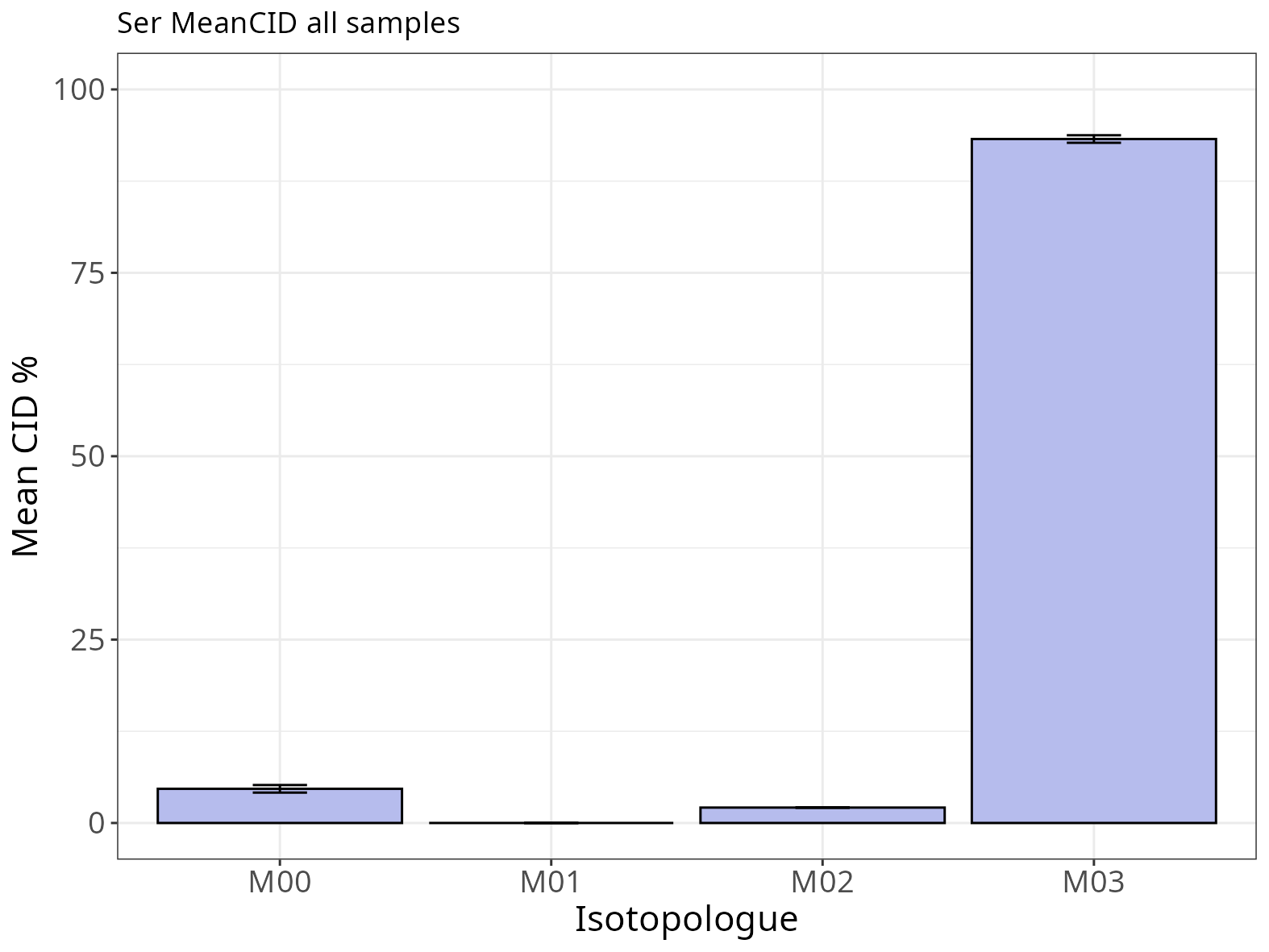

### CID_AA_Thr.png

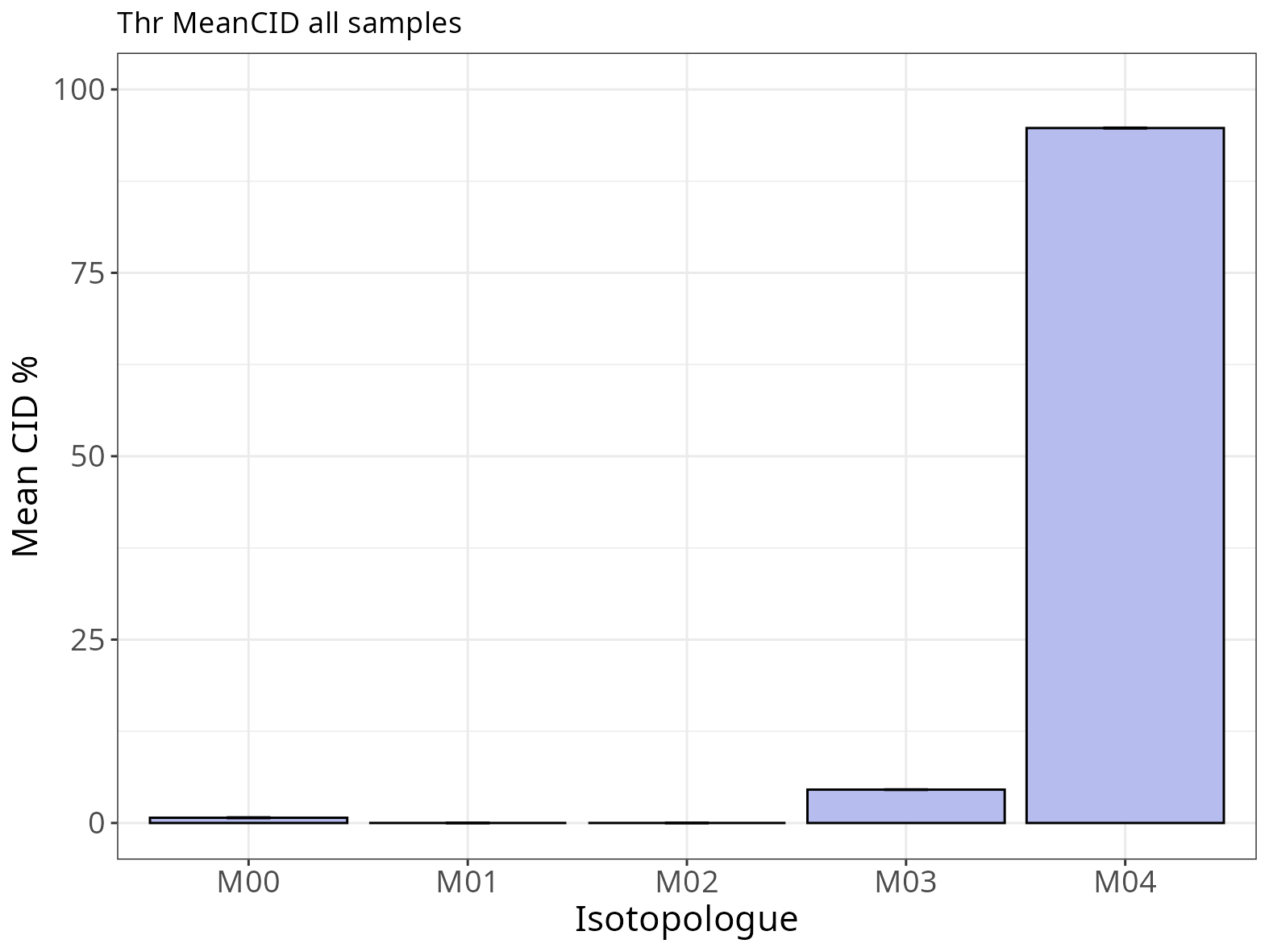

### CID_AA_Trp.png

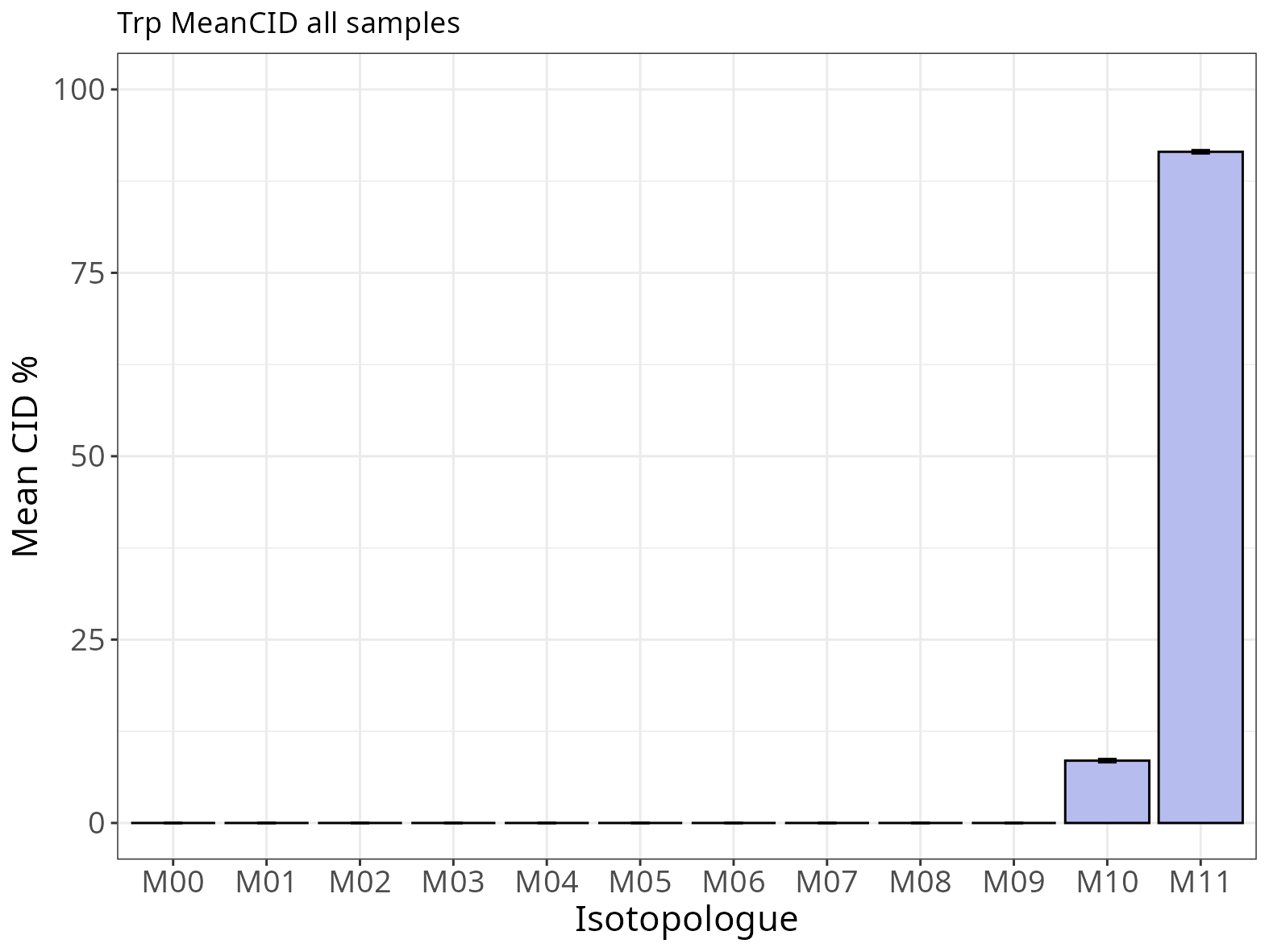

### CID_AA_Tyr.png

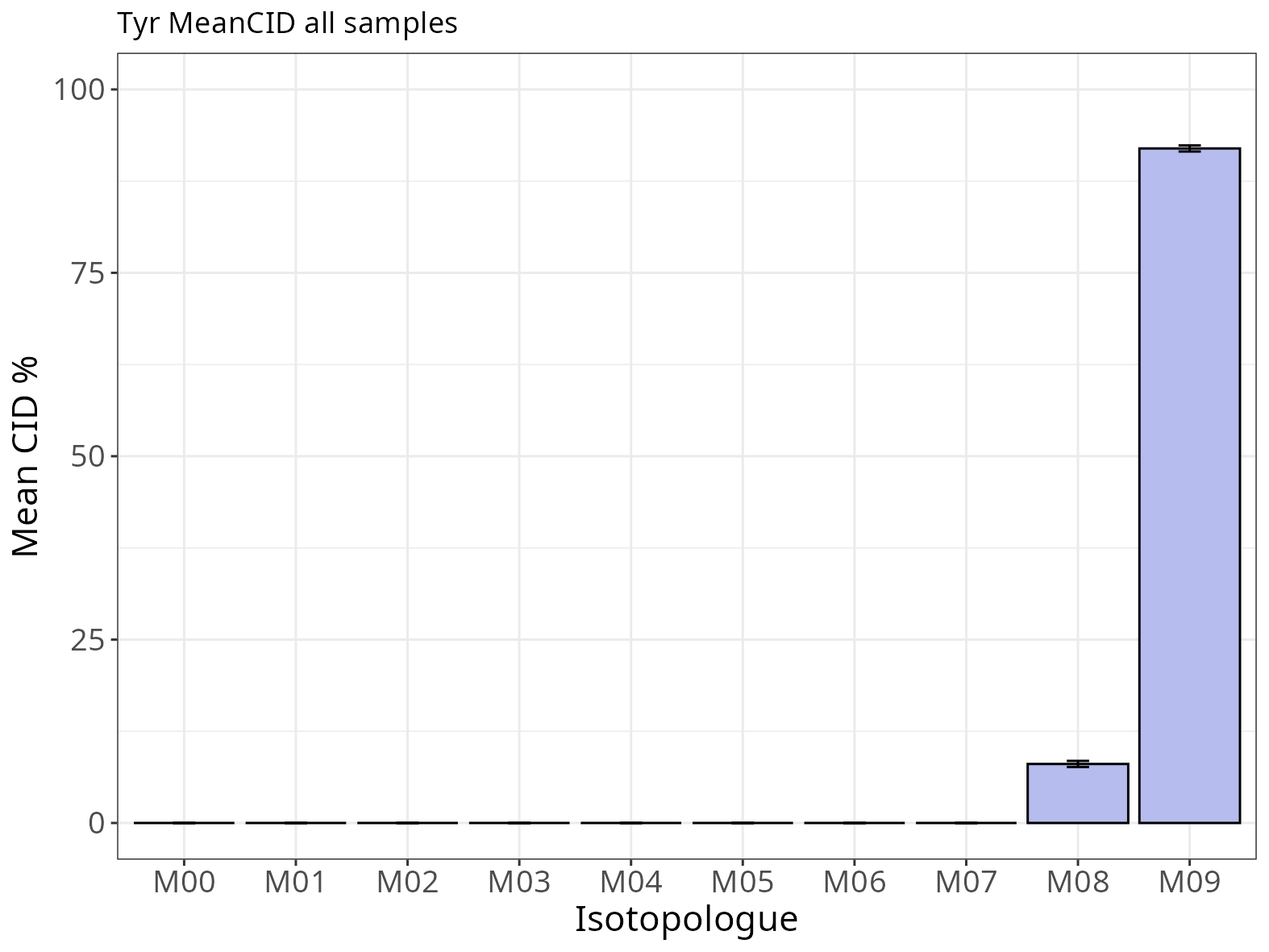

### CID_AA_Val.png

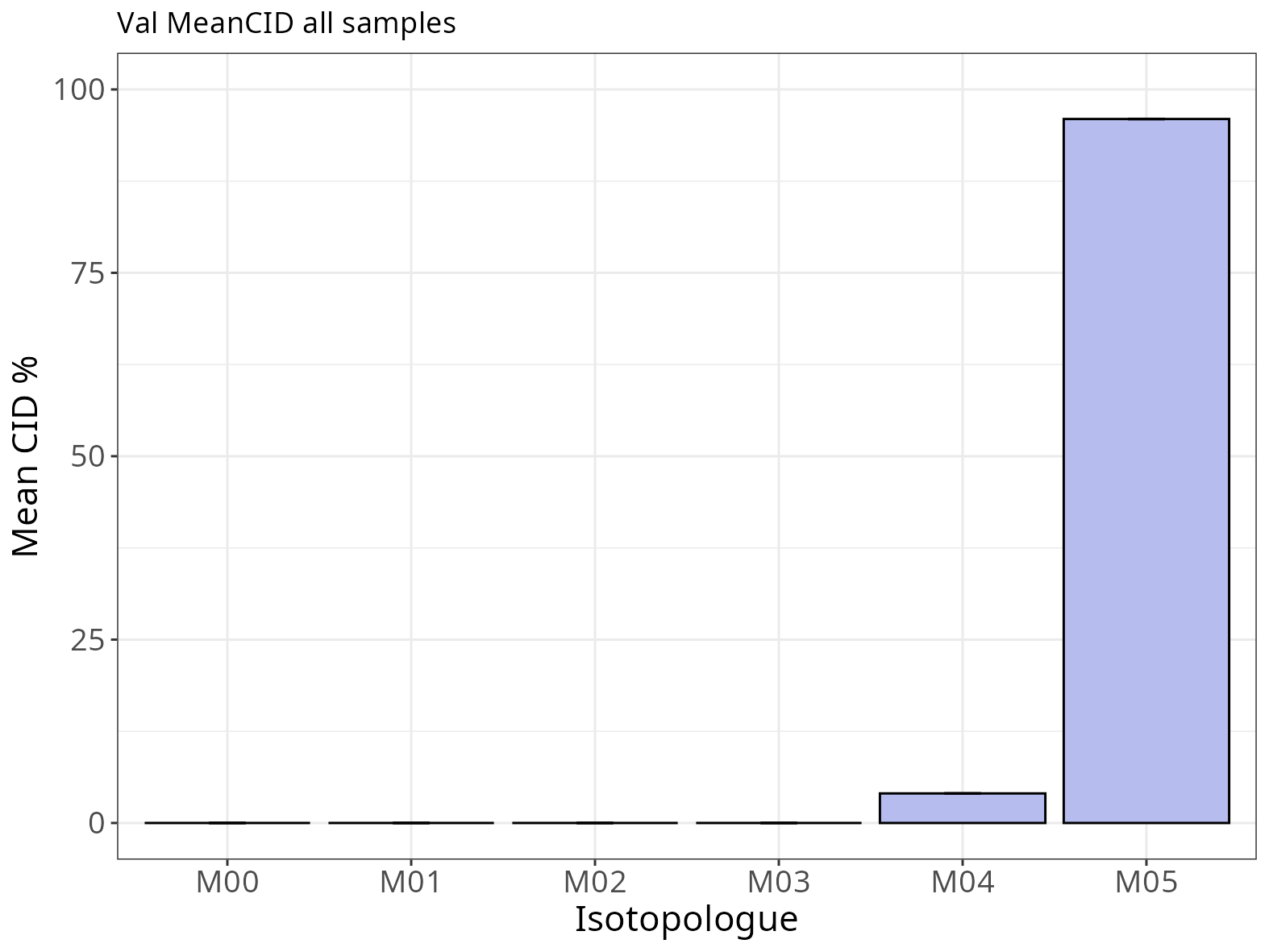

### CID_Met Cycle_CSH.png

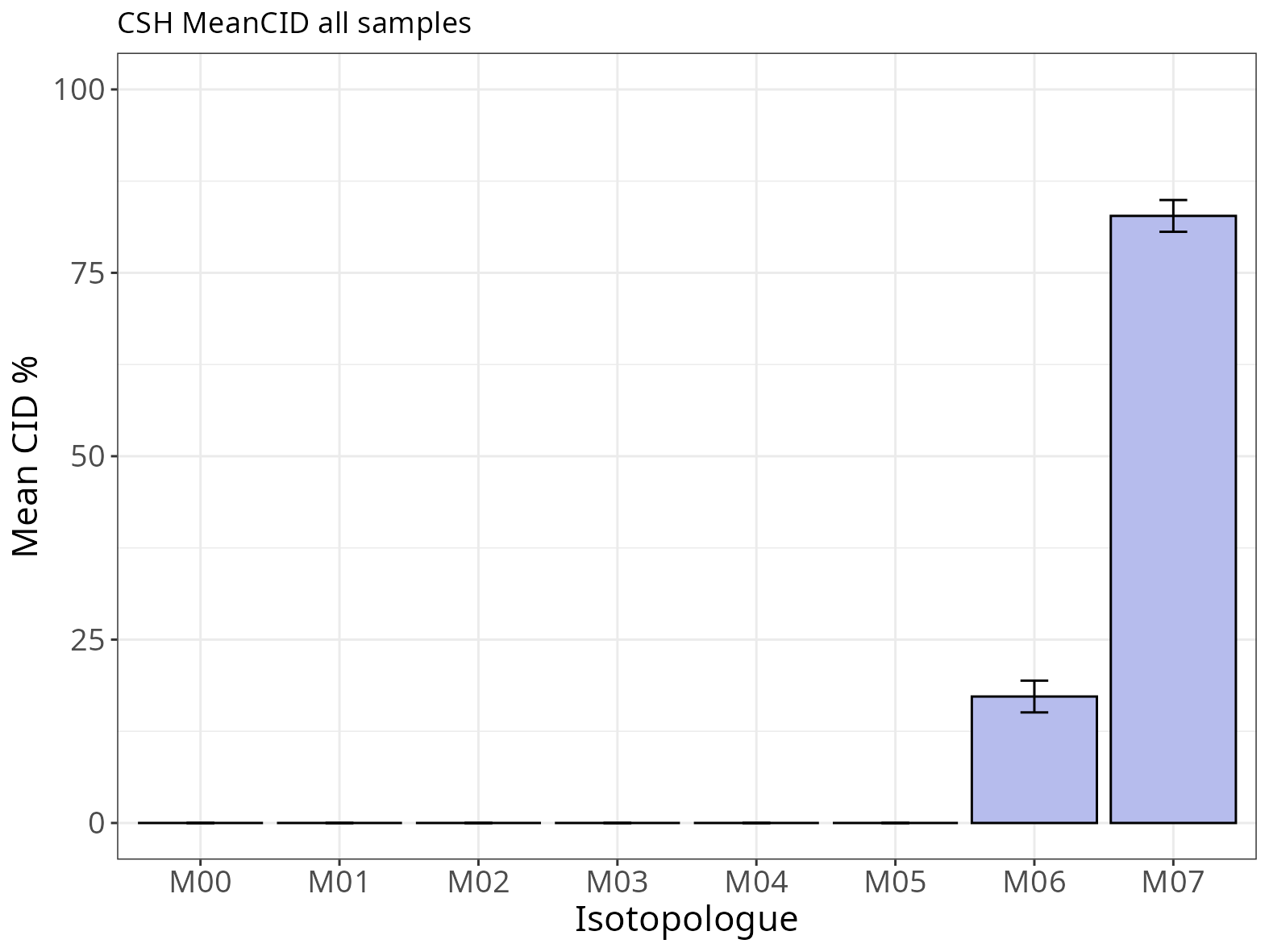

### CID_Met Cycle_GABA.png

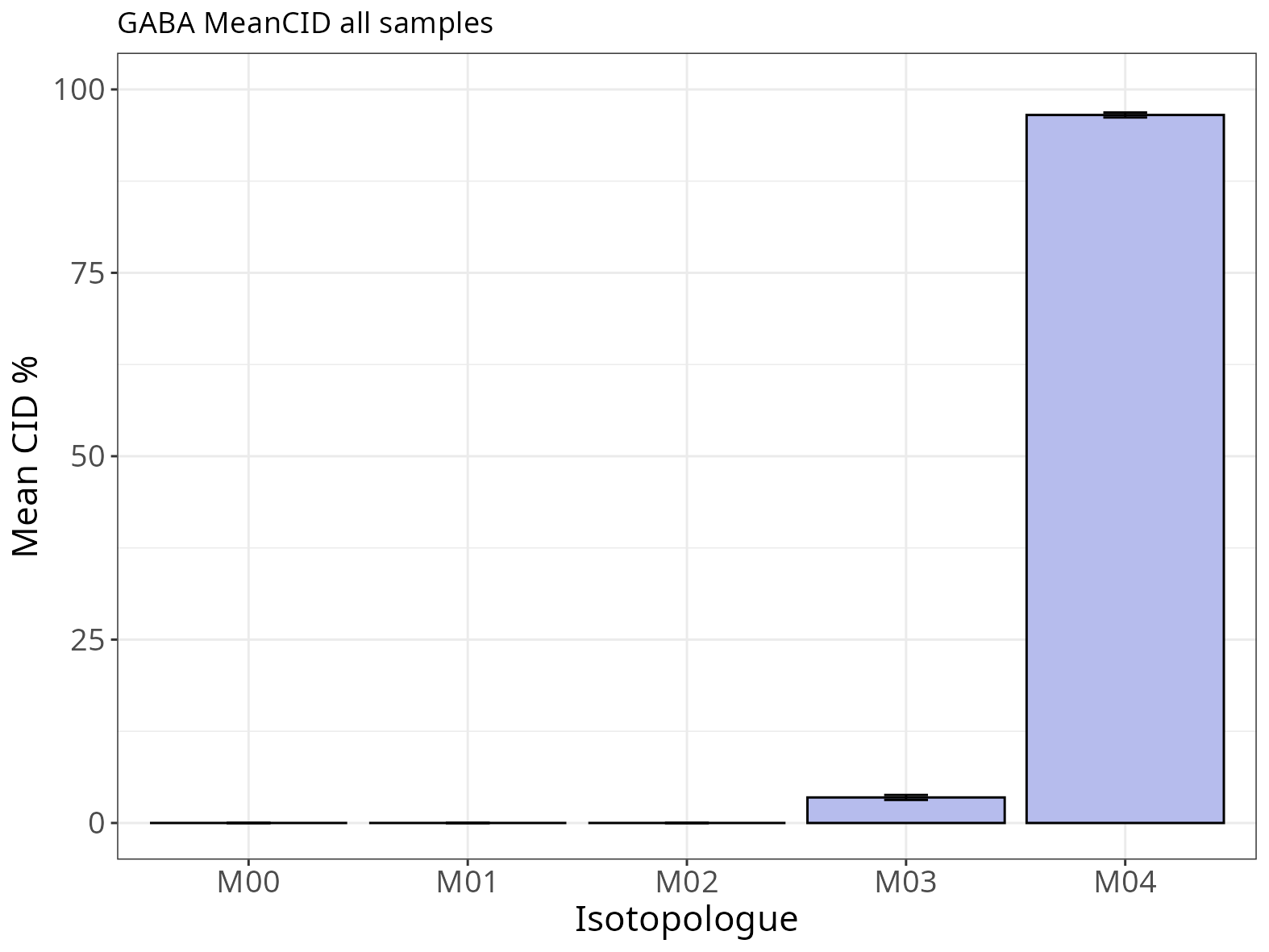

### CID_Met Cycle_GSH.png

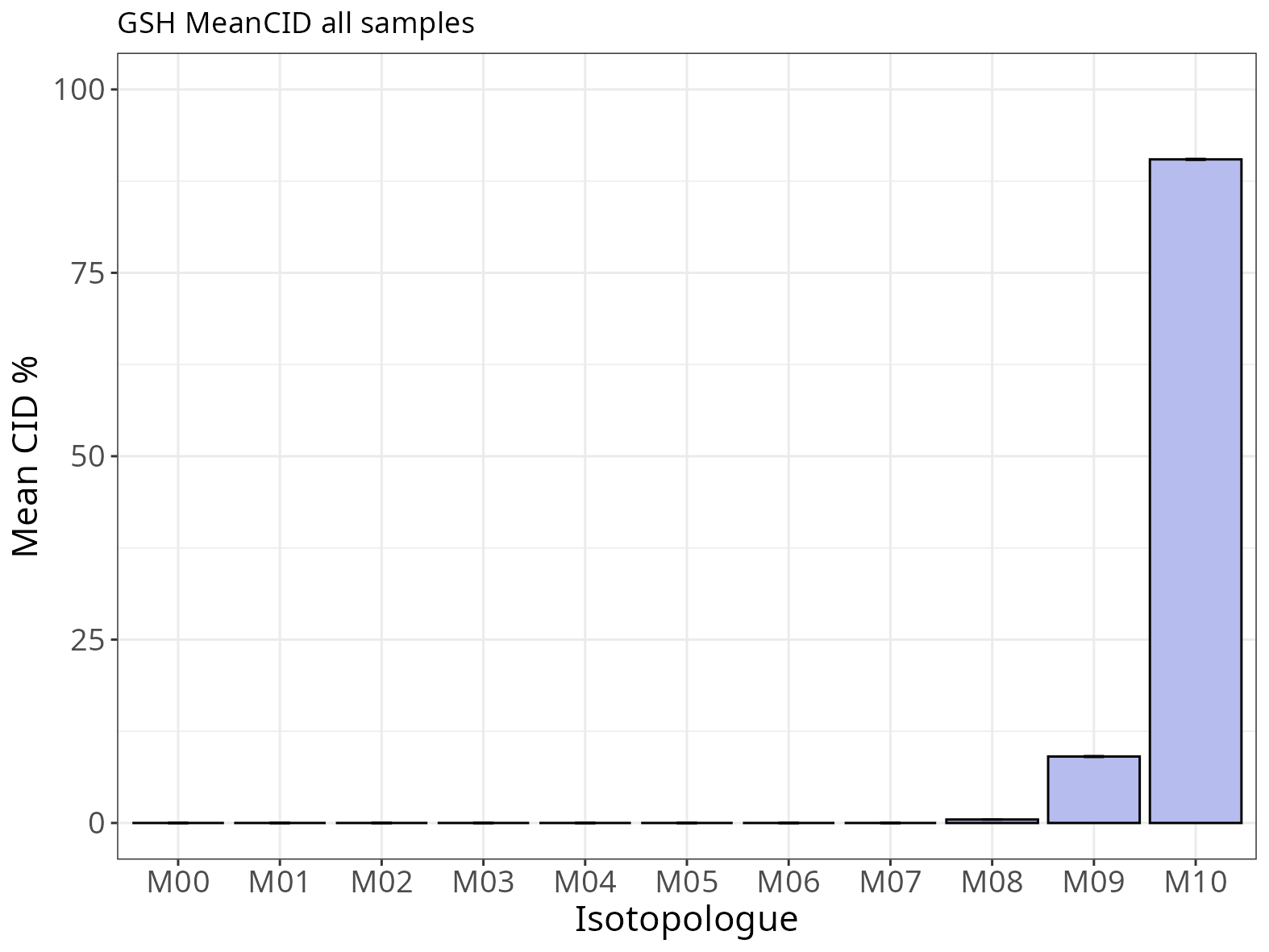

### CID_Met Cycle_HomoCys.png

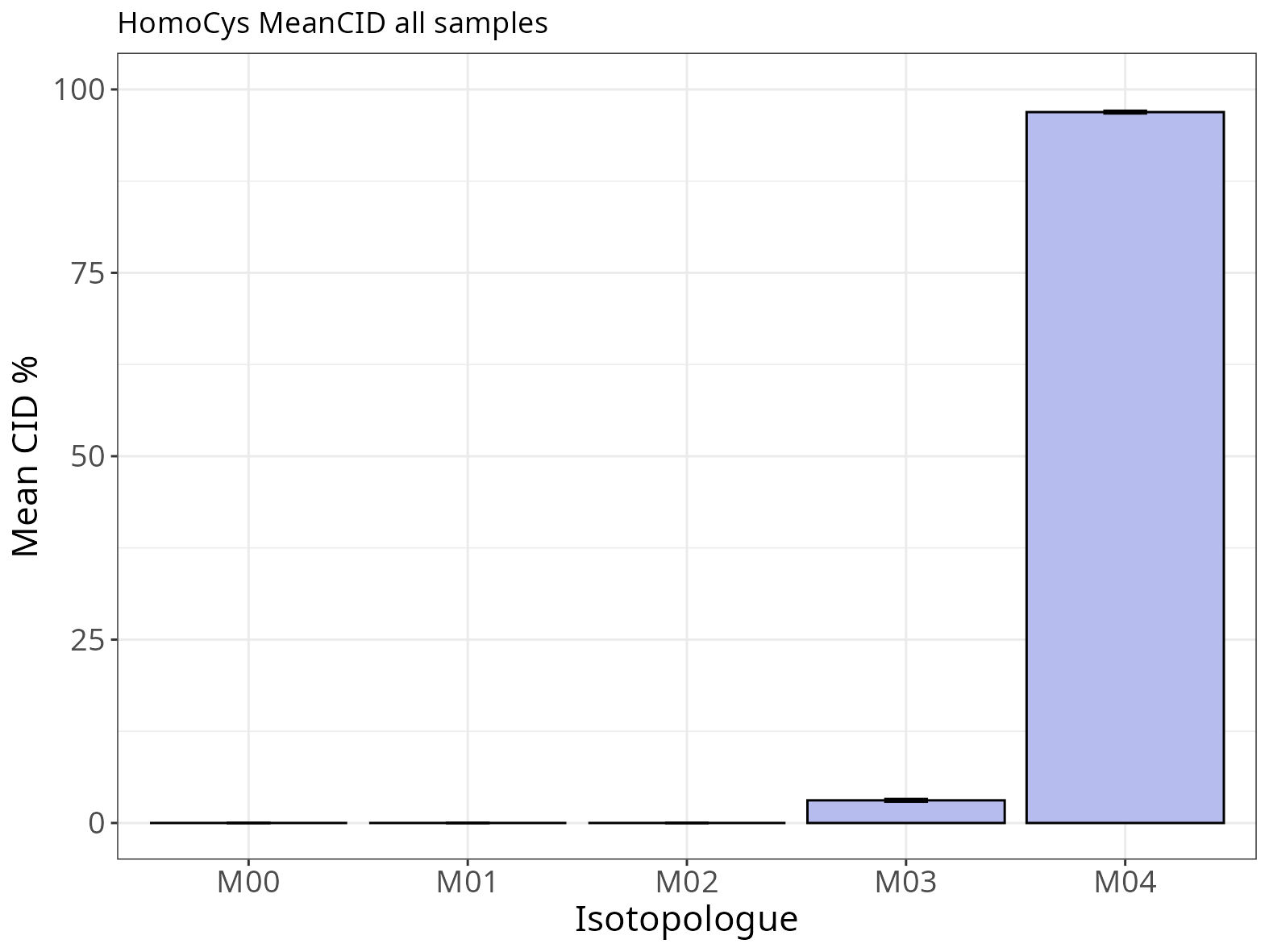

### CID_Met Cycle_SAH.png

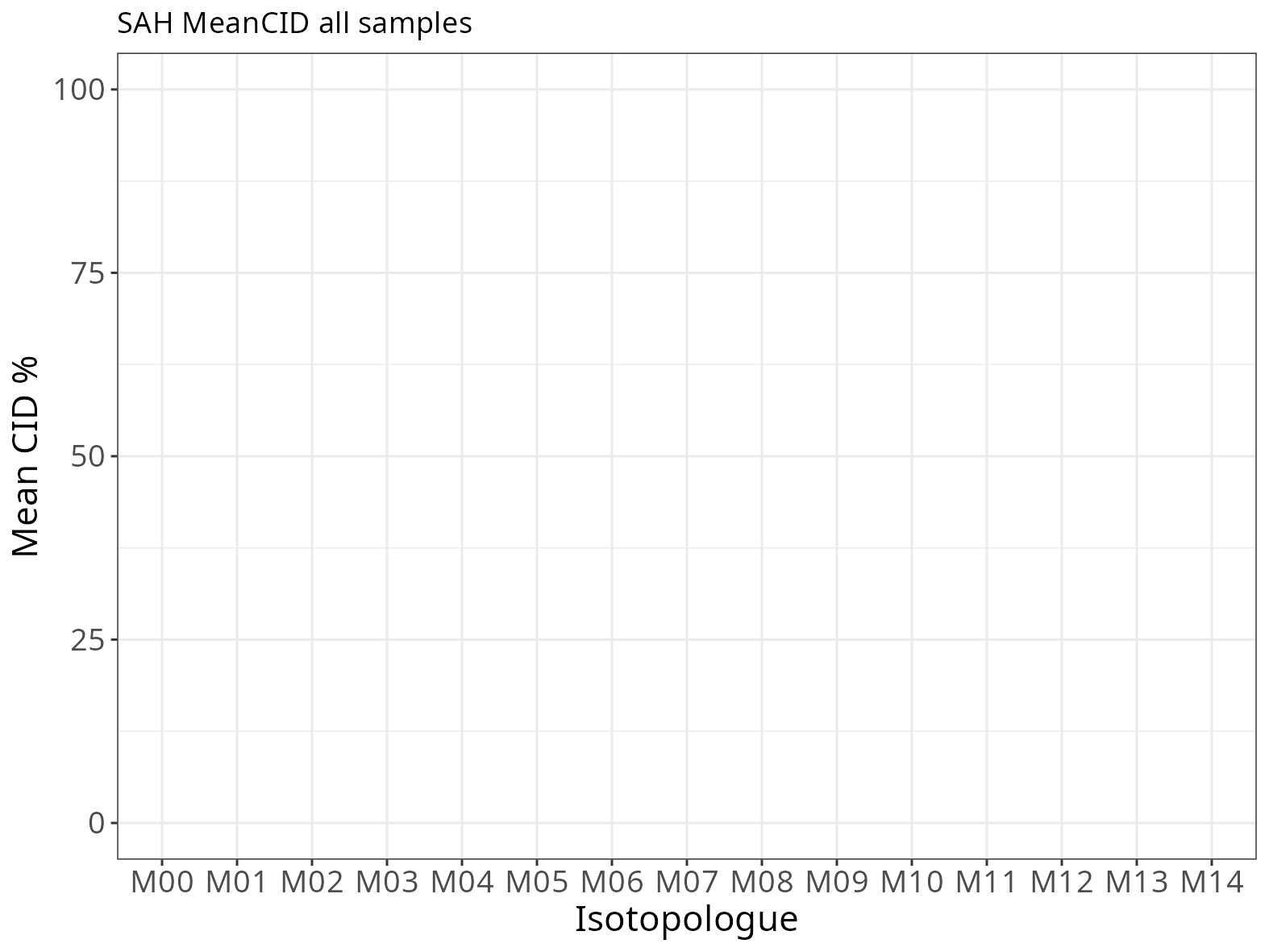

### CID_Met Cycle_SAM.png

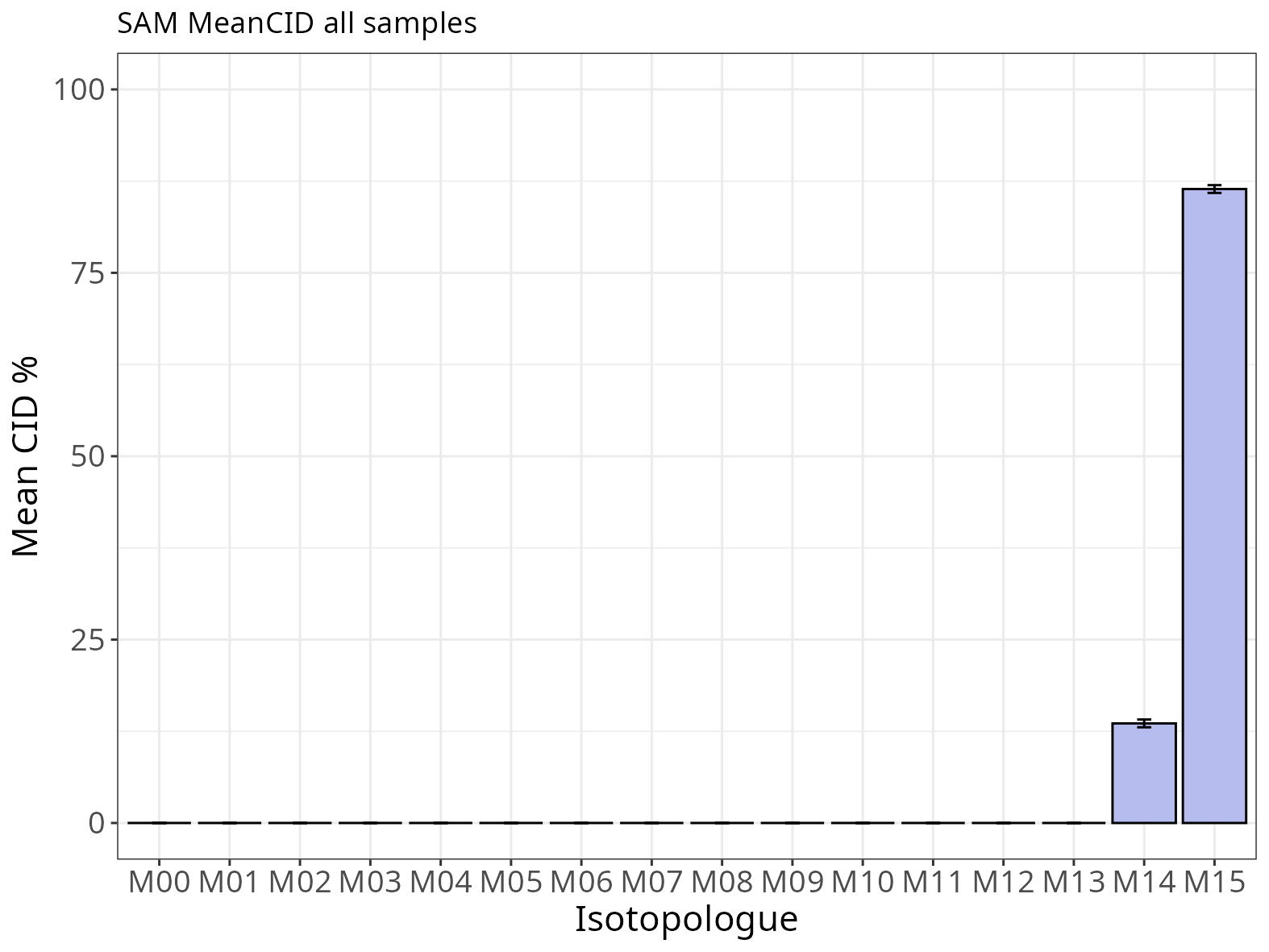

### CID_NoClass_3HMGCoA.png

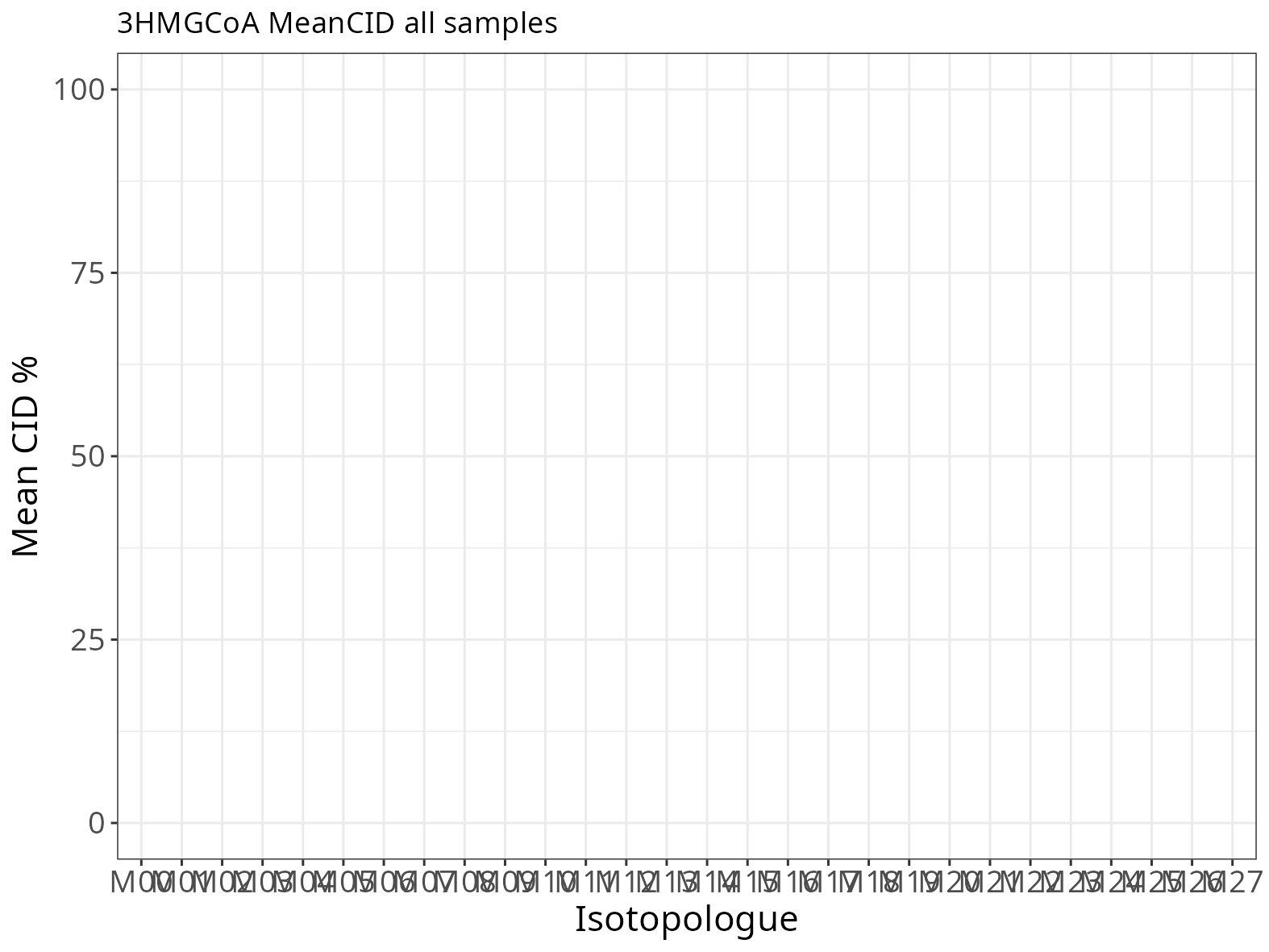

### CID_NoClass_AcetylCoA.png

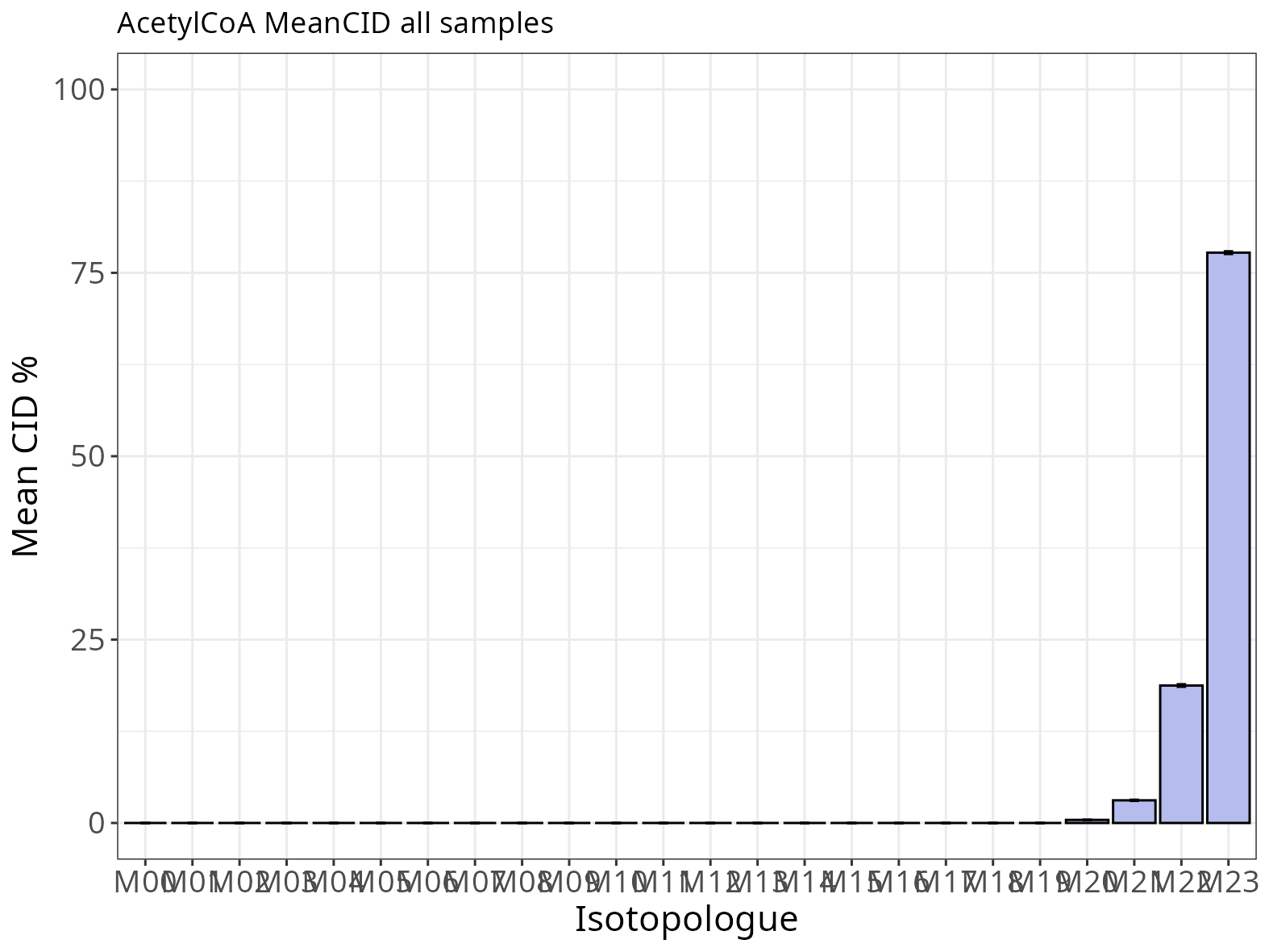

### CID_NoClass_ButyrylCoA.png

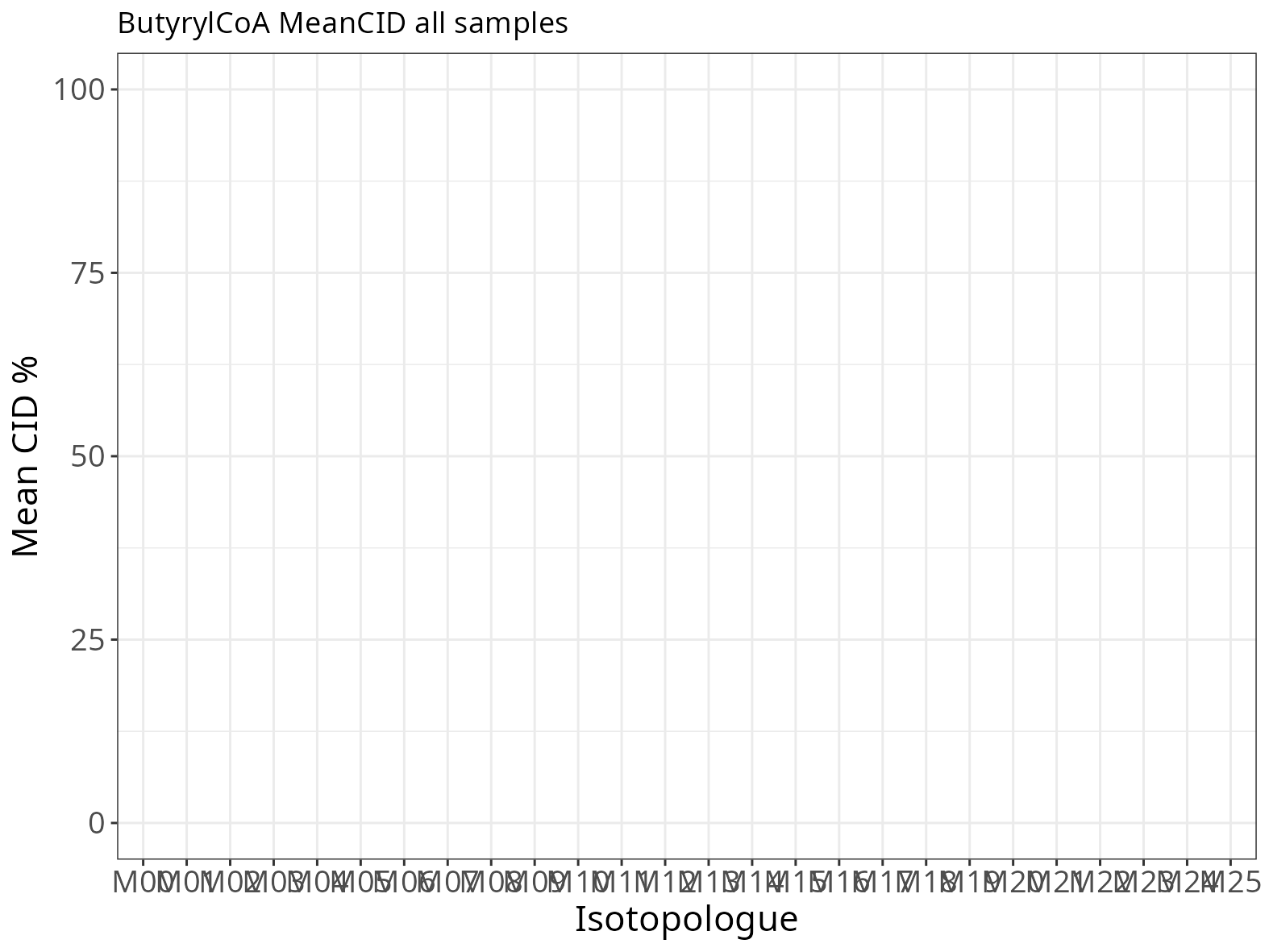

### CID_NoClass_CoASH.png

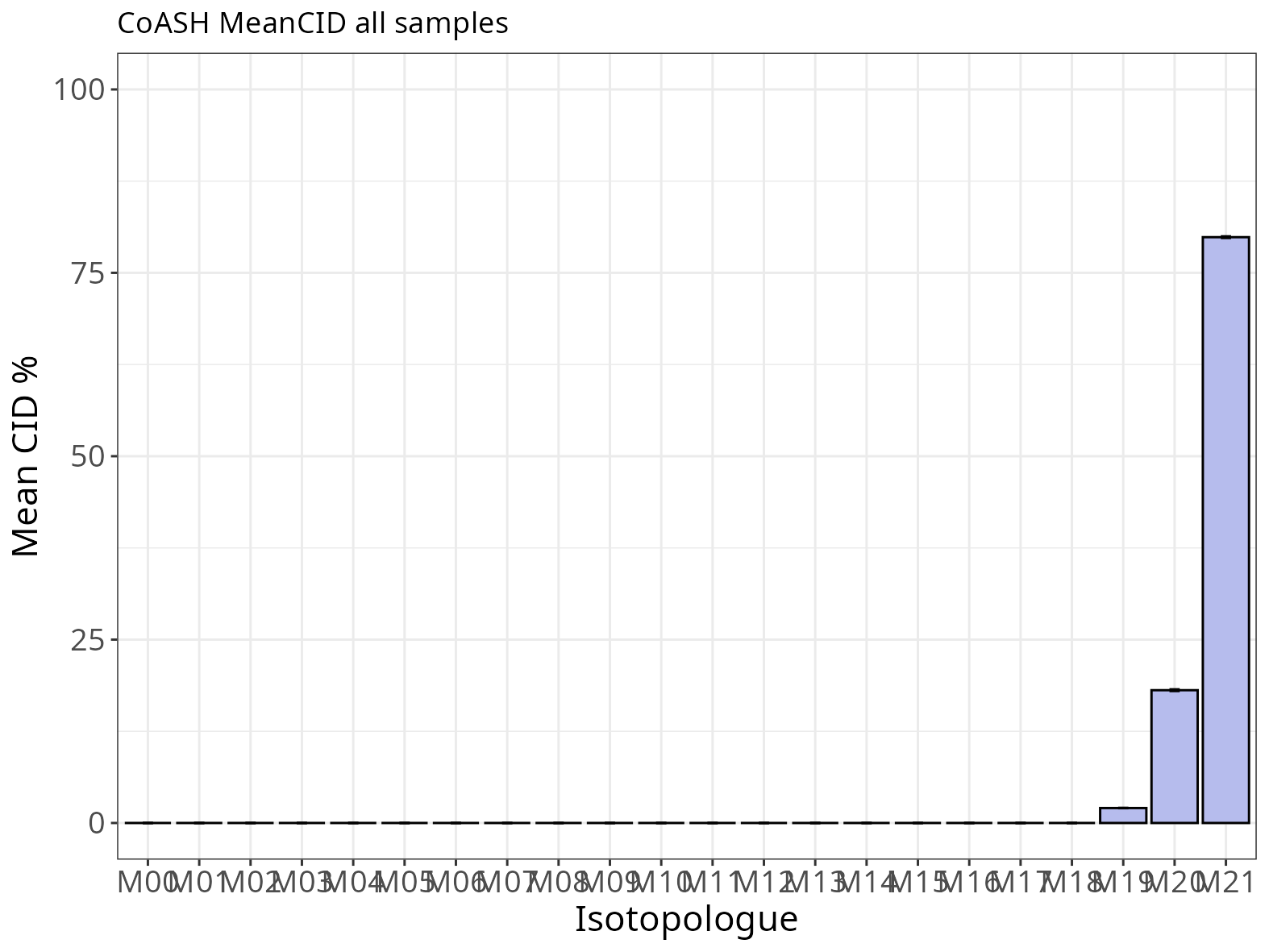

### CID_NoClass_mMalonylCoA_SuccinylCoA.png

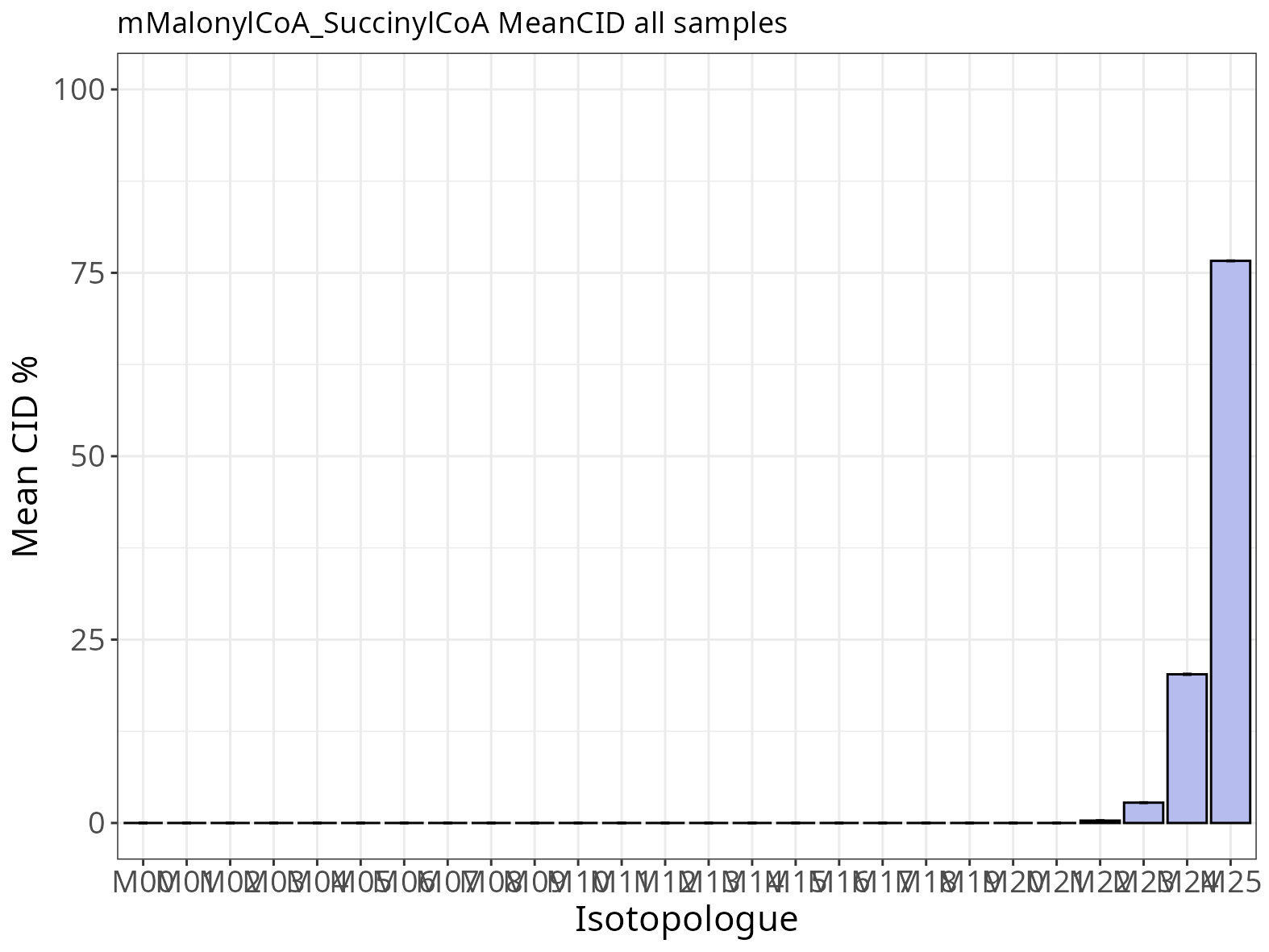

### CID_NoClass_PropCoA.png

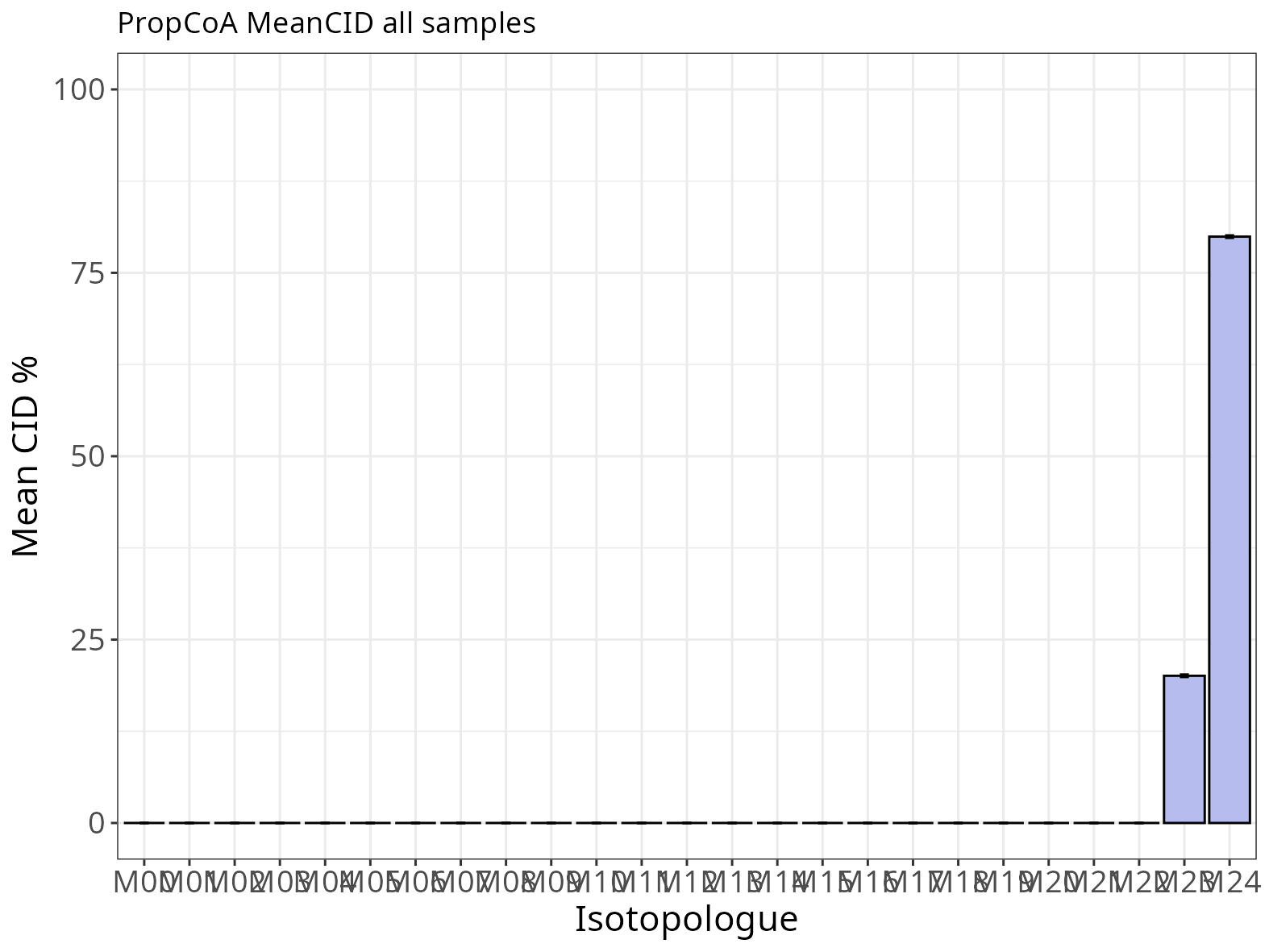

### CID_Polyamines_Cadaverine.png

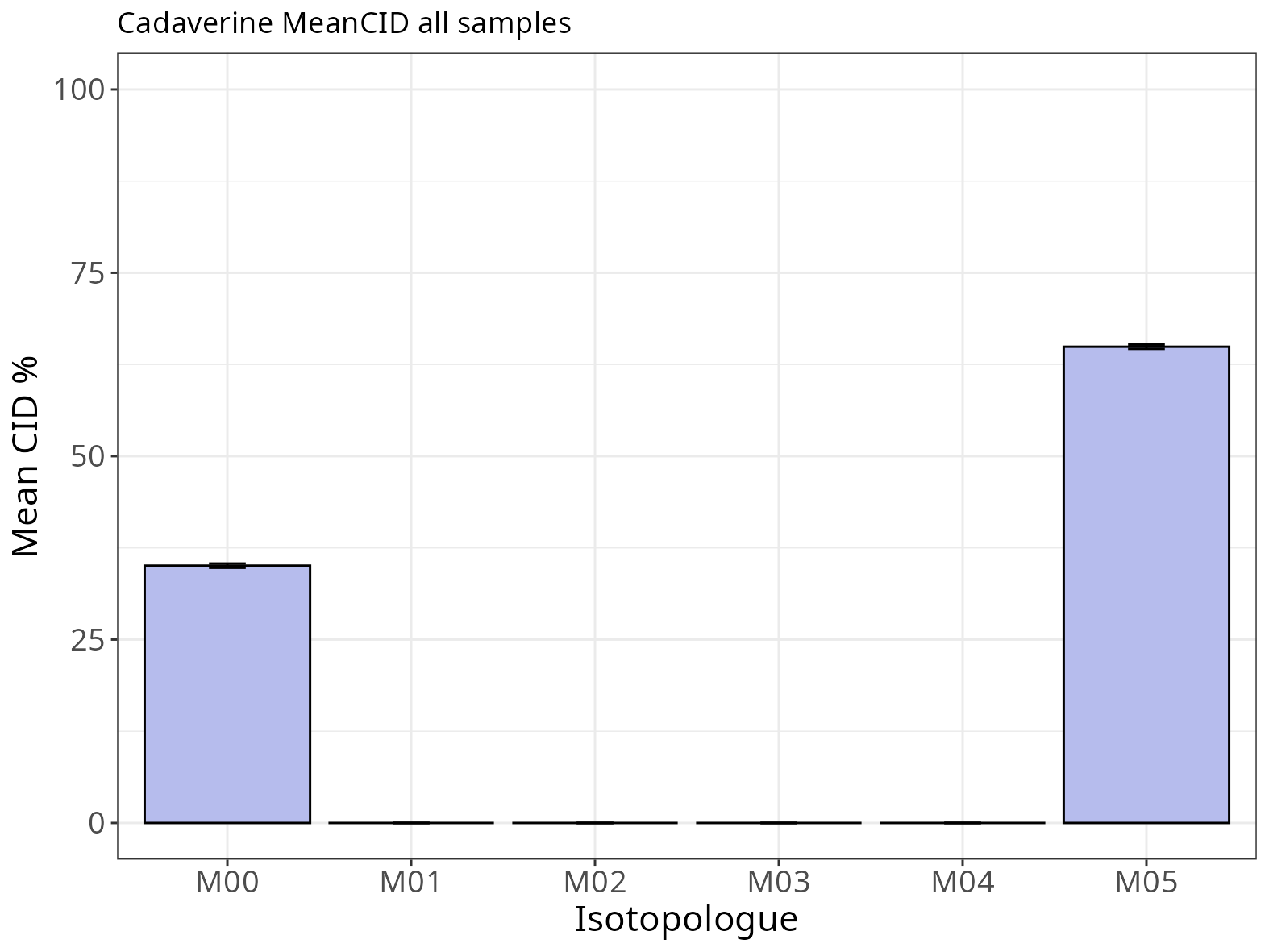

### CID_Polyamines_Putrescine.png

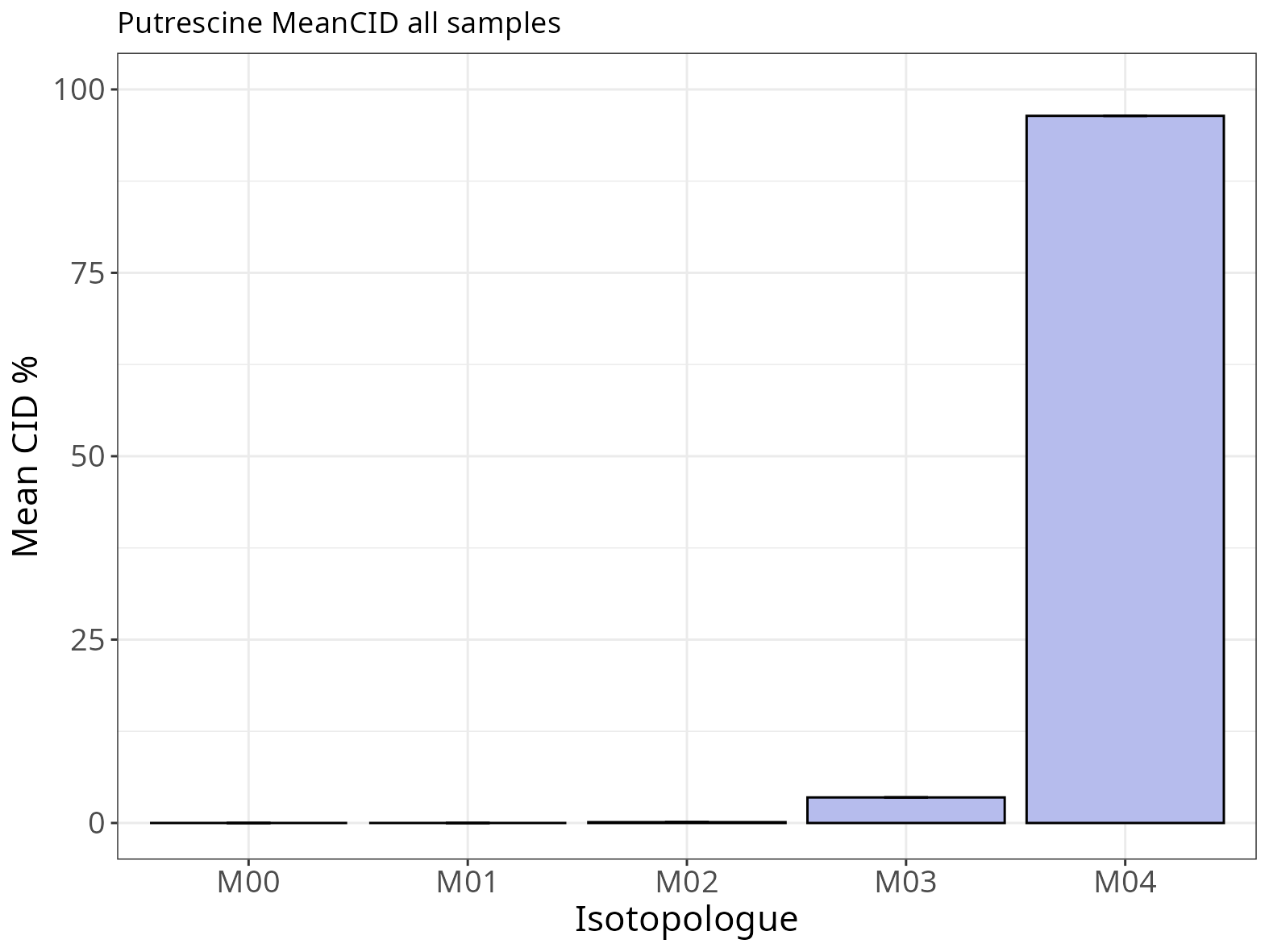
