## Supplementary figures and images for "ISpickR: A Shiny-based tool for characterizing and selecting Isotopically Labelled Internal Standards for mass-spectrometry-driven metabolomic quantification"

### AREA_AA_Ala.png

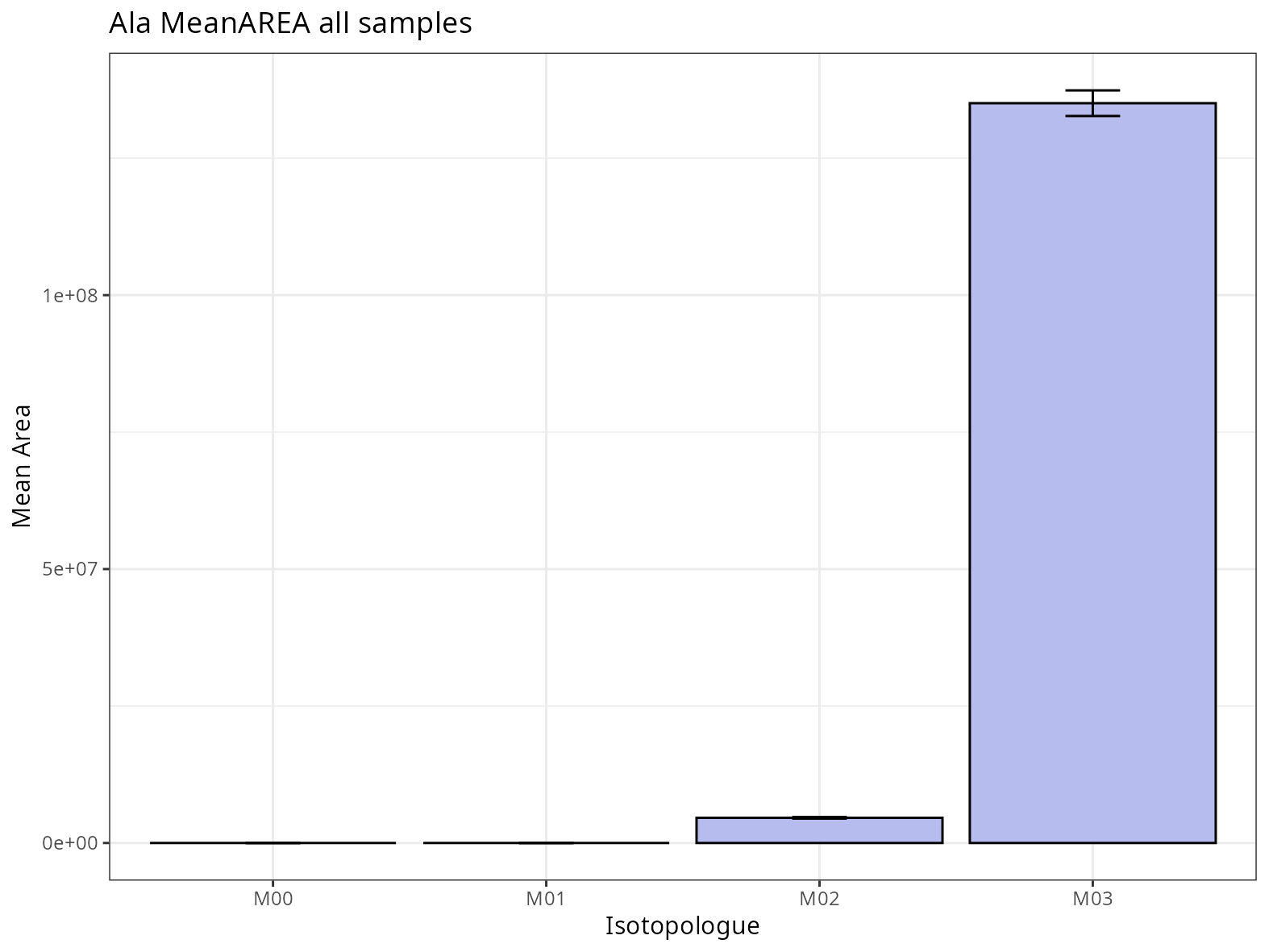

### AREA_AA_Arg.png

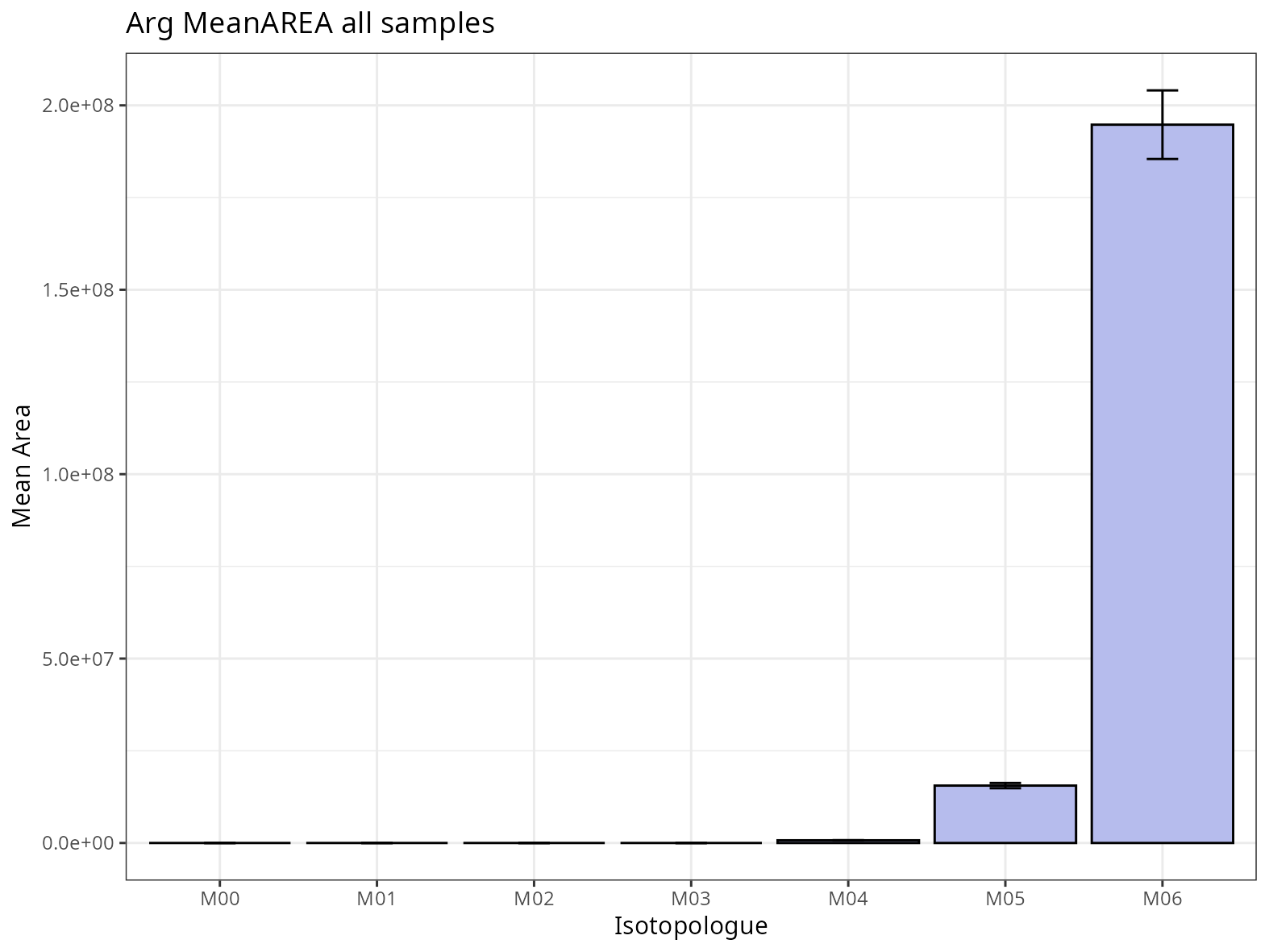

### AREA_AA_Asn.png

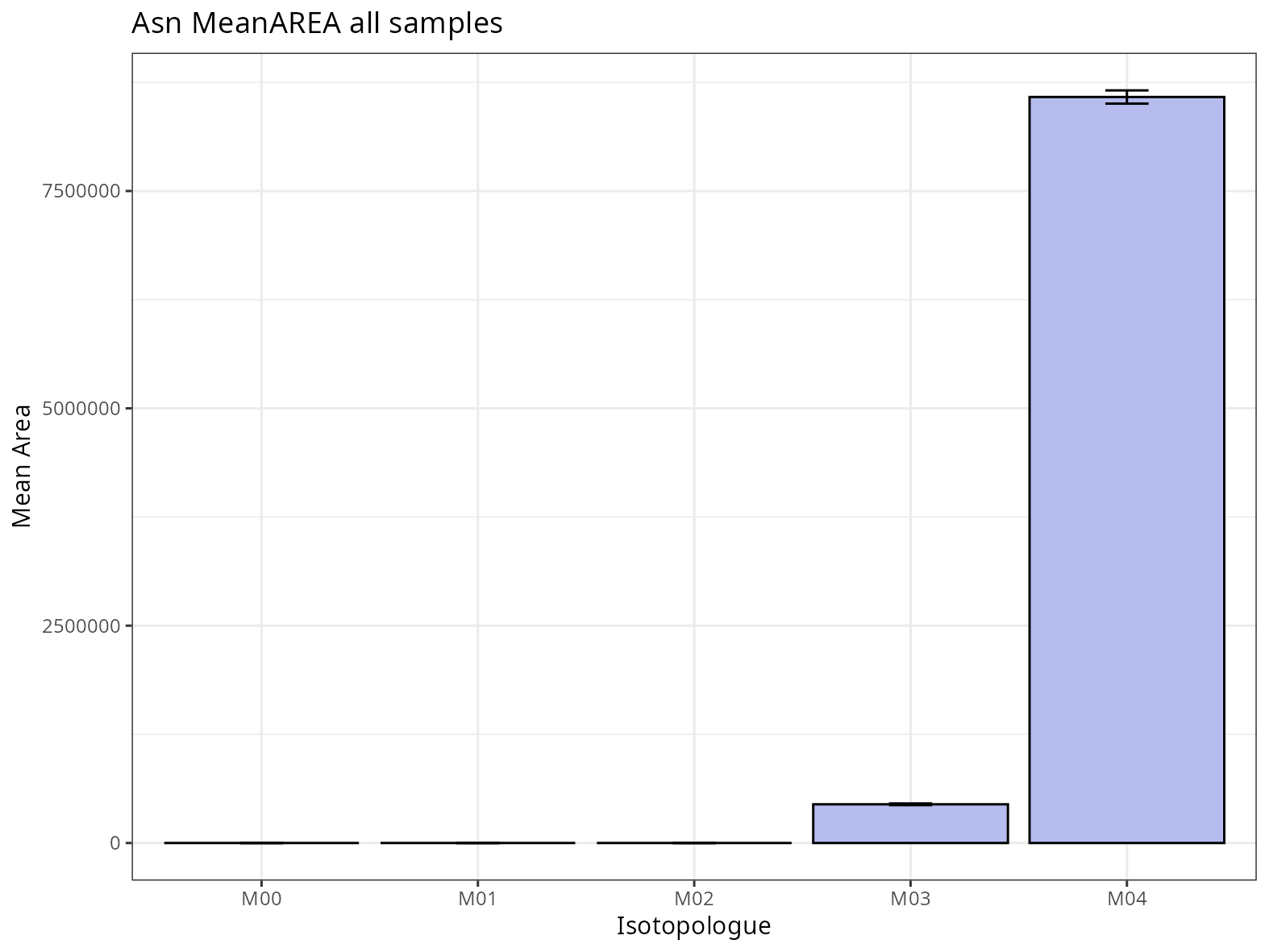

### AREA_AA_Asp.png

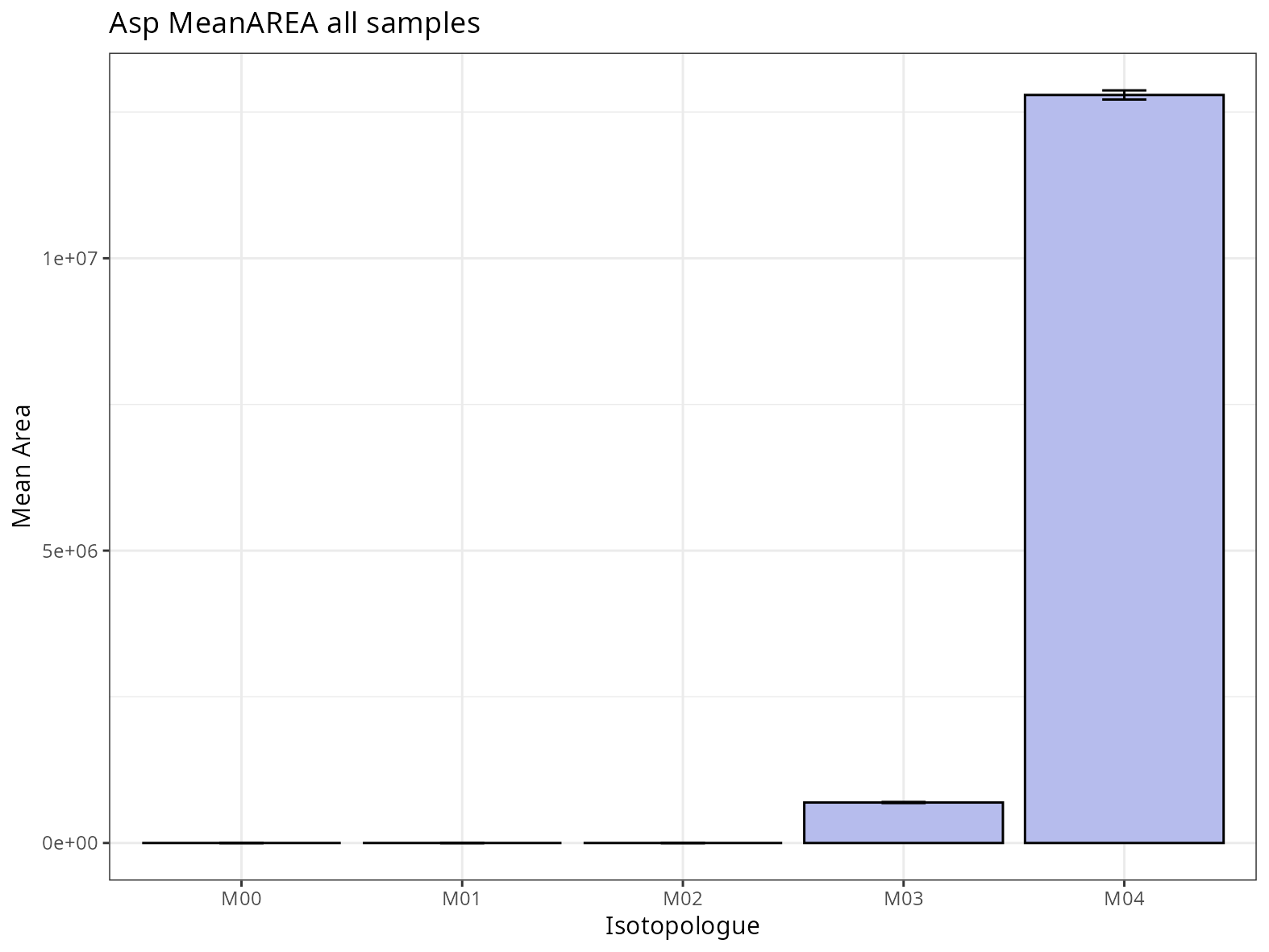

### AREA_AA_Gln.png

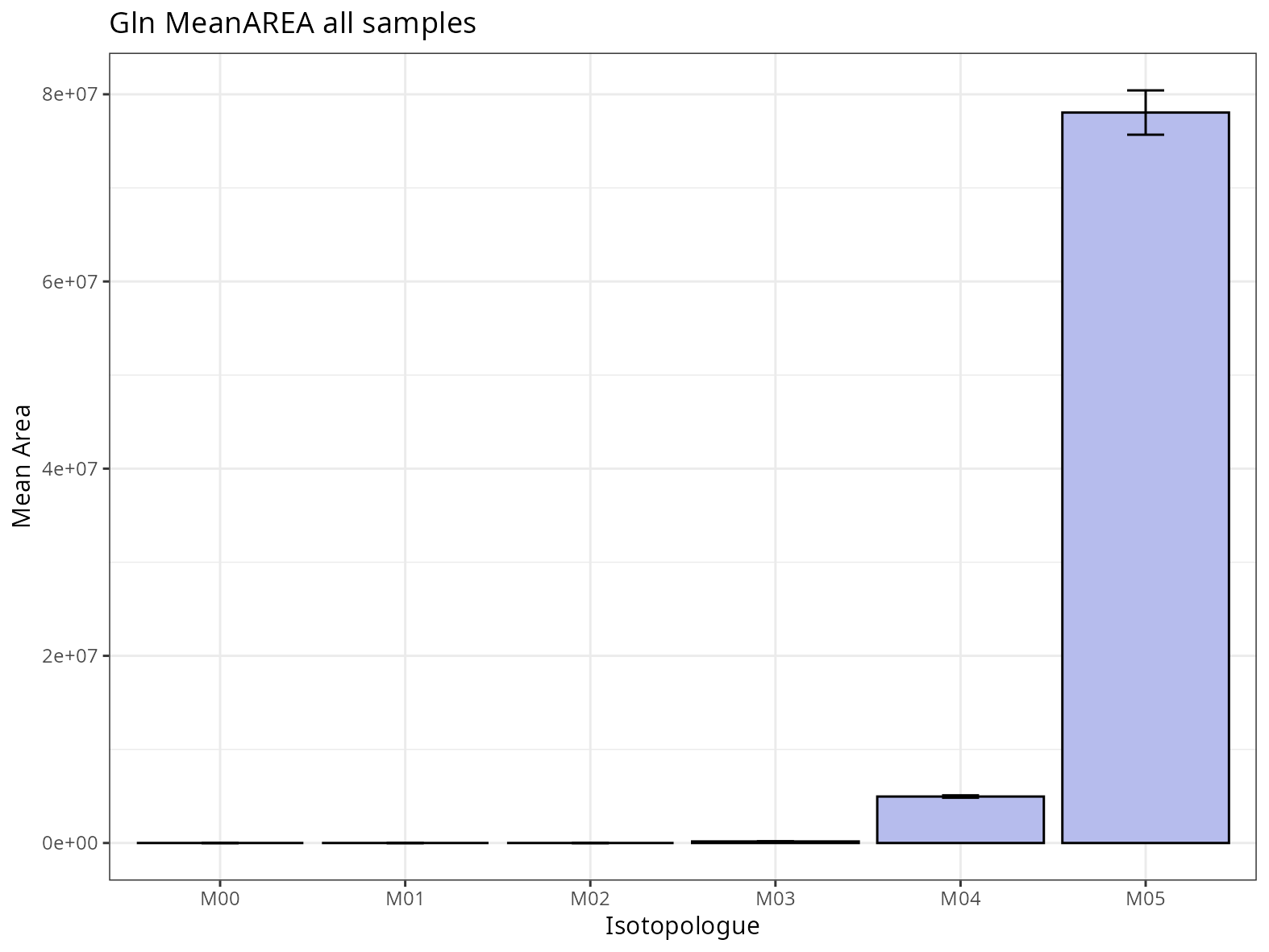

### AREA_AA_Glu.png

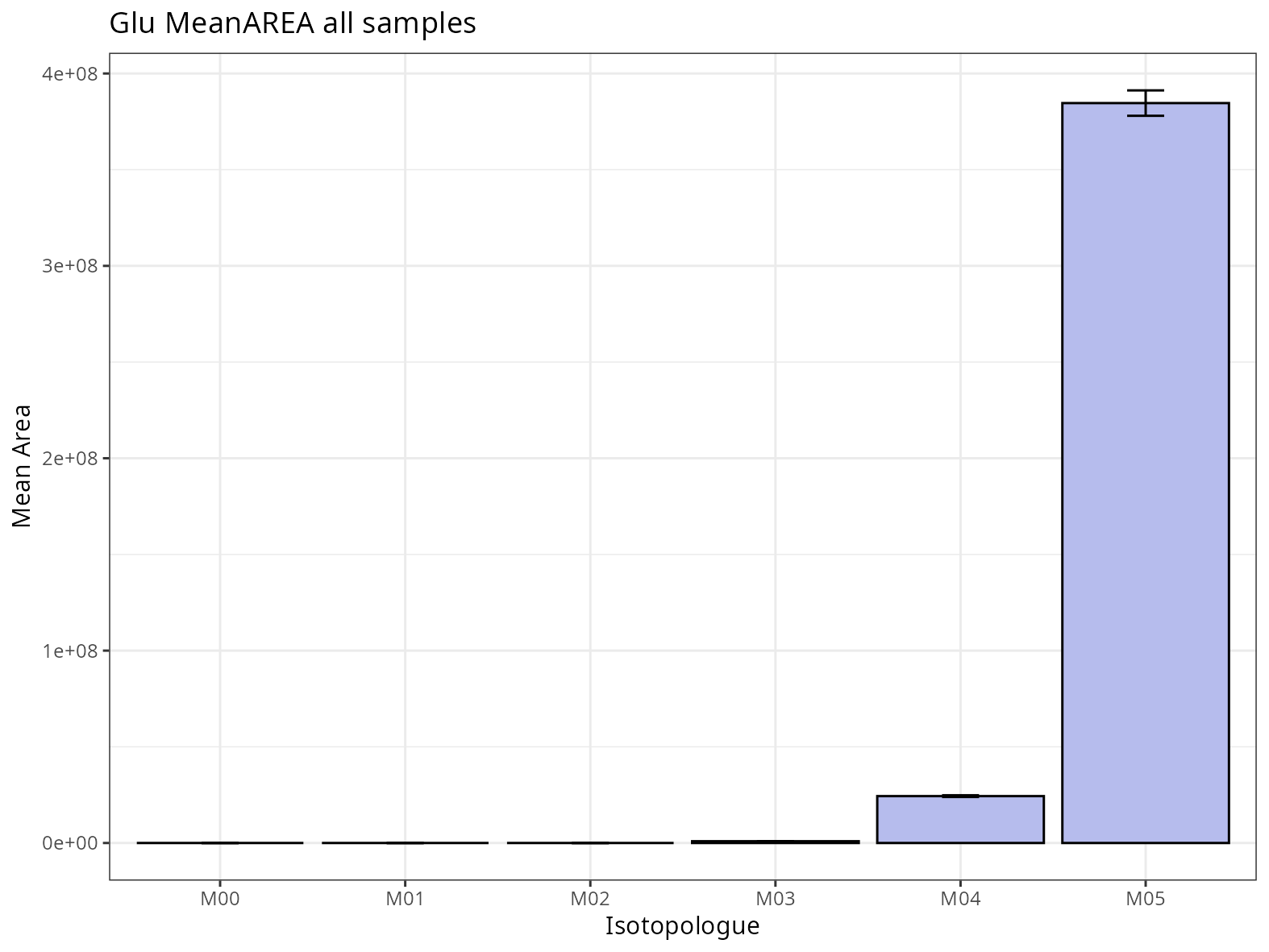

### AREA_AA_Gly.png

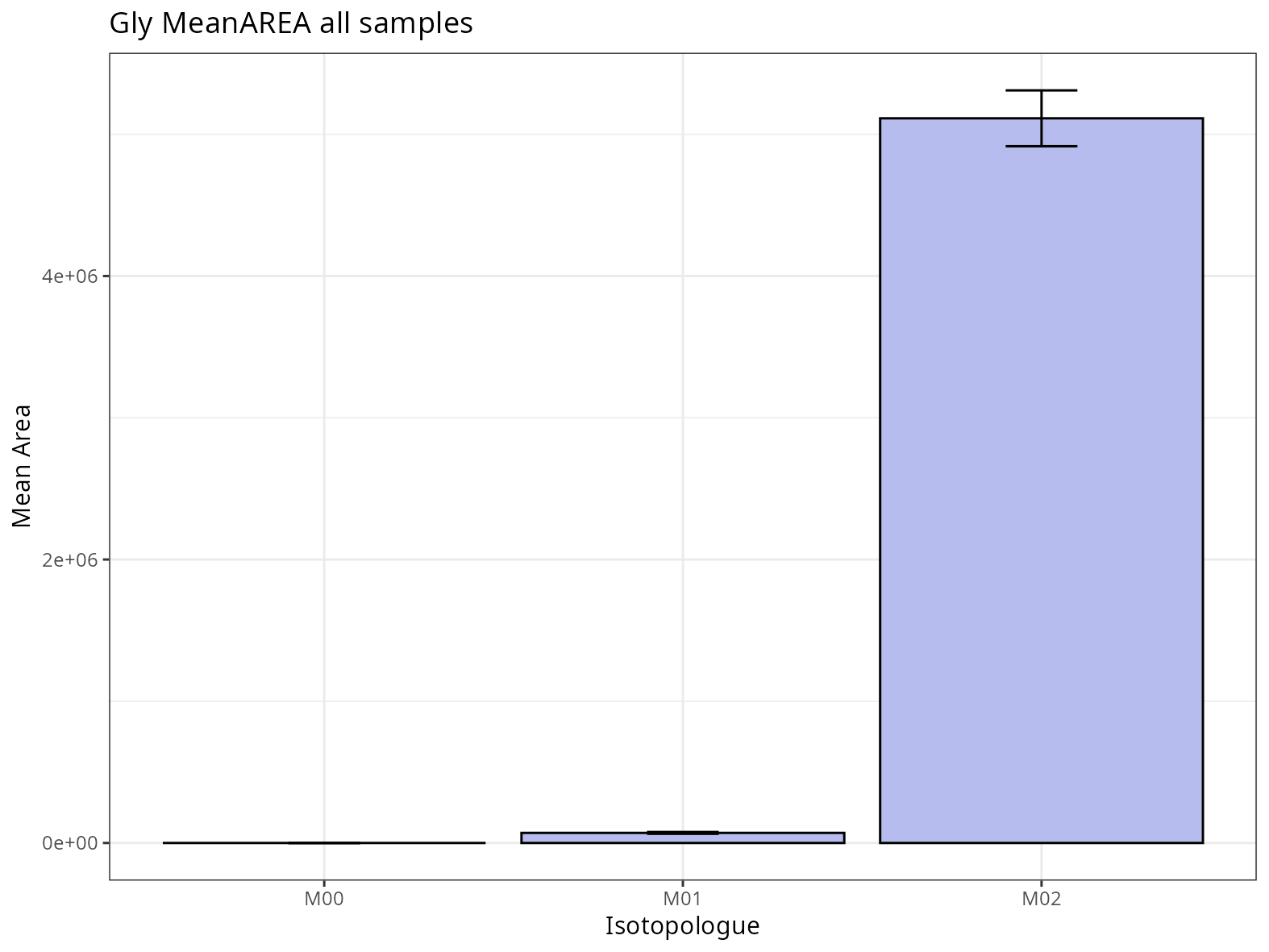

### AREA_AA_His.png

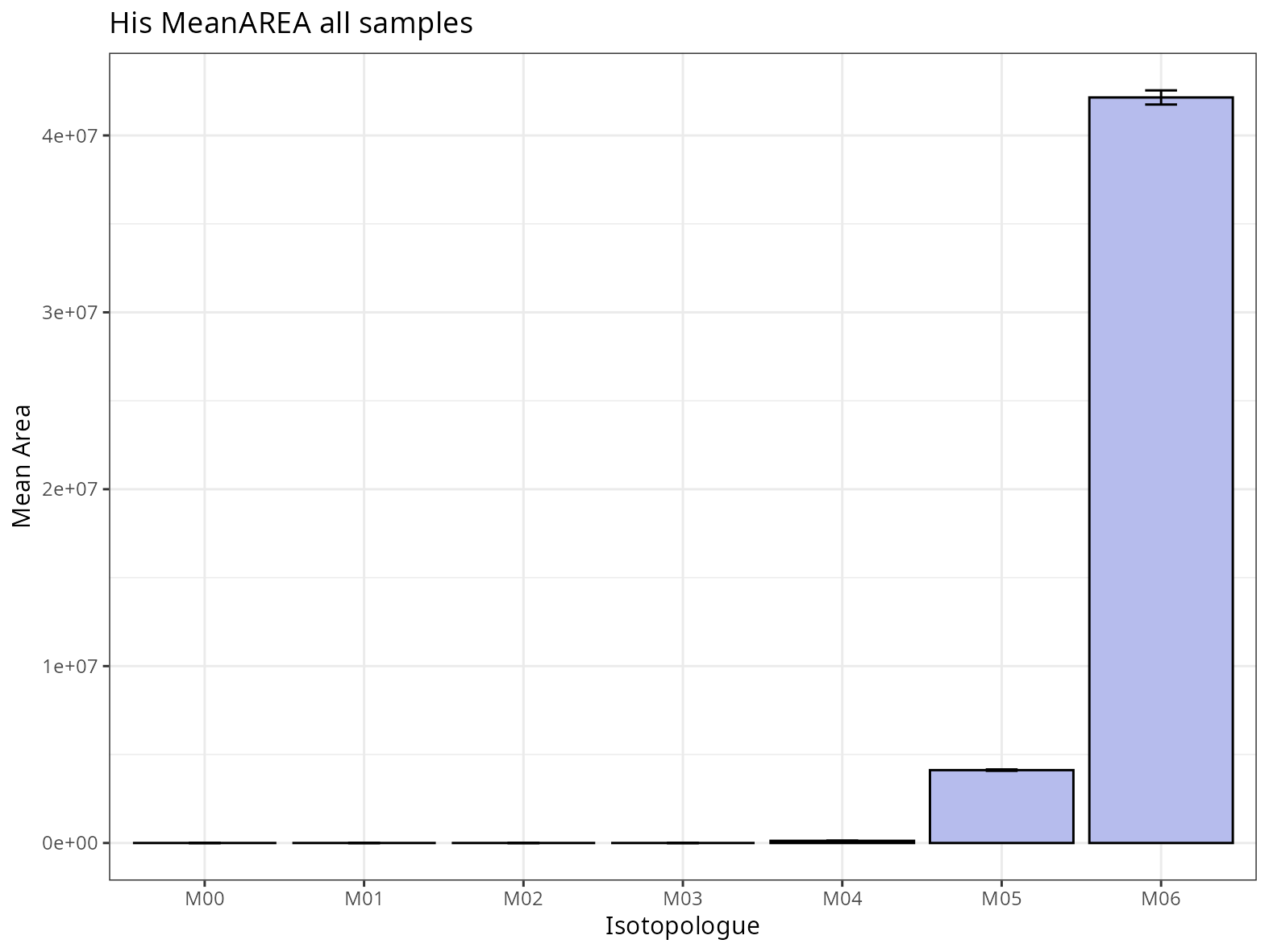

### AREA_AA_Ile.png

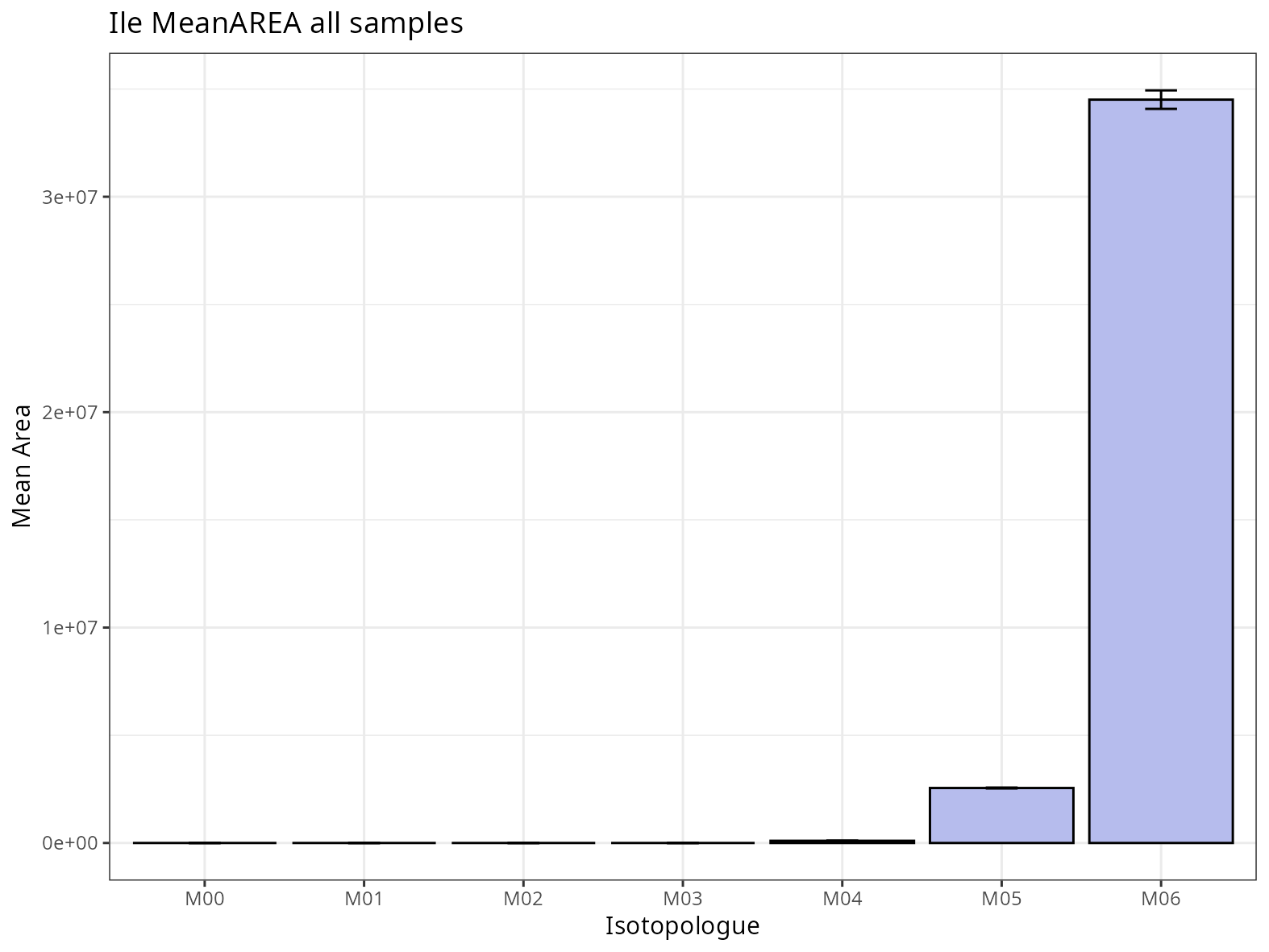

### AREA_AA_Leu.png

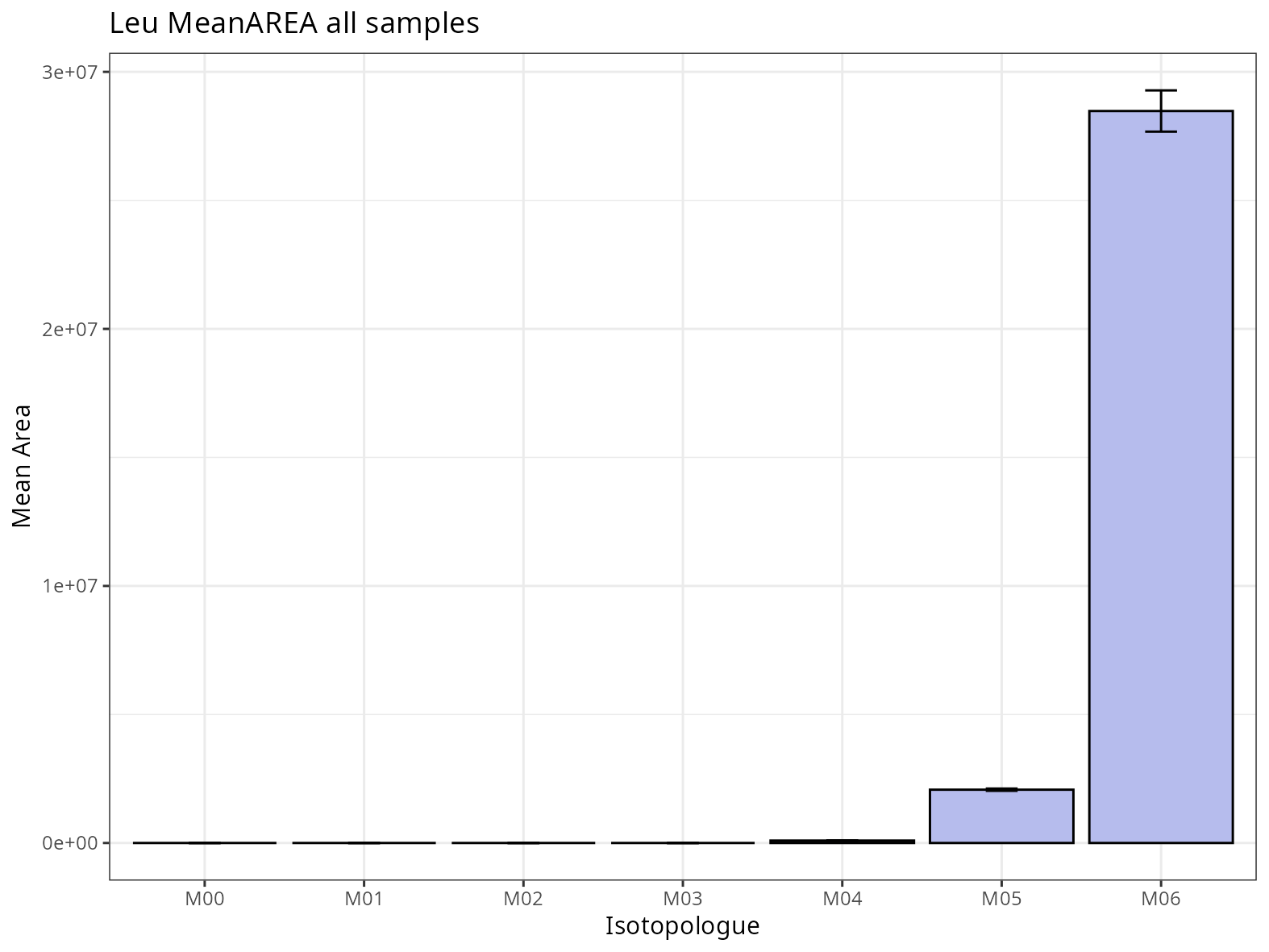

### AREA_AA_Lys.png

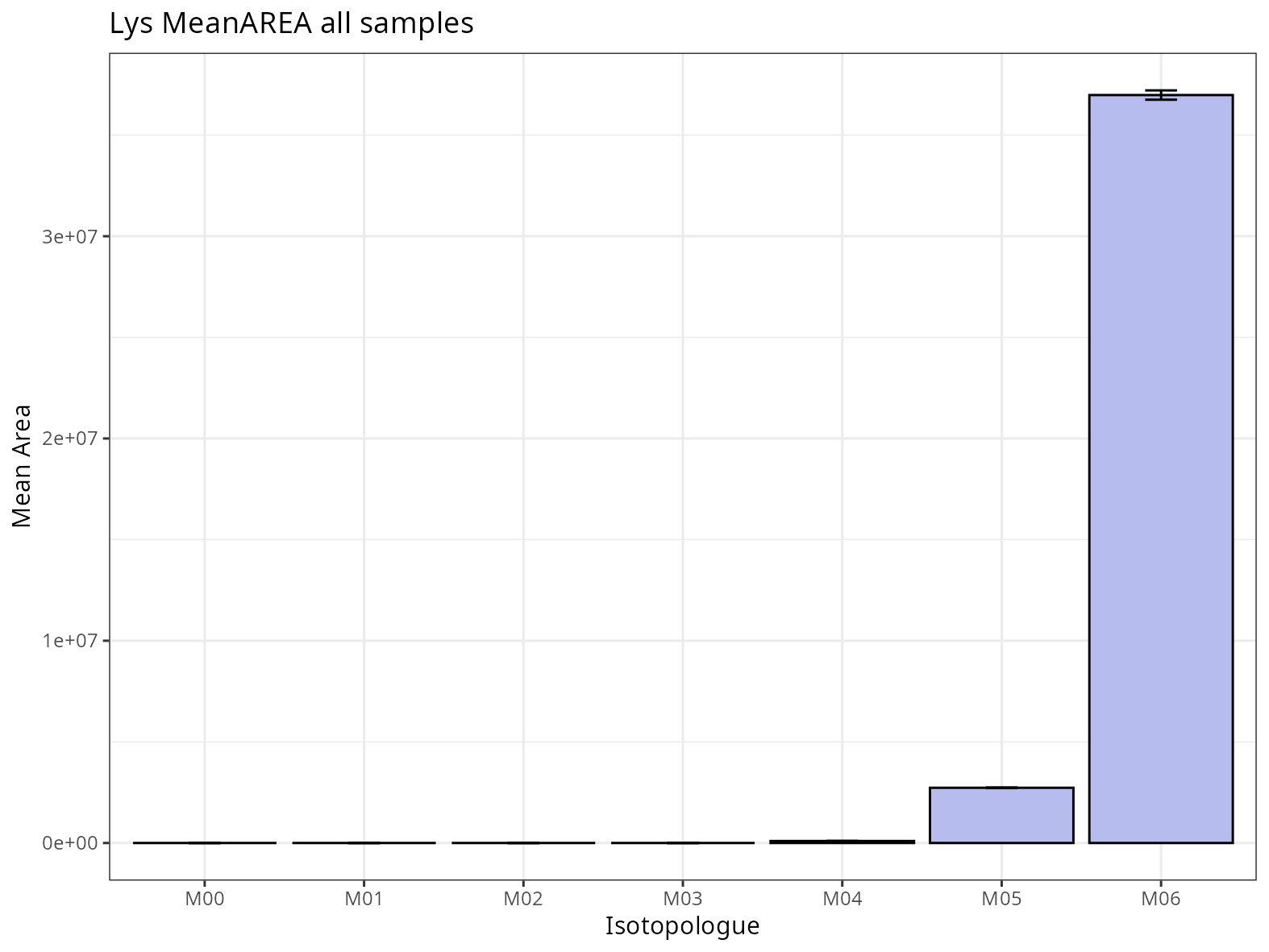

### AREA_AA_Met.png

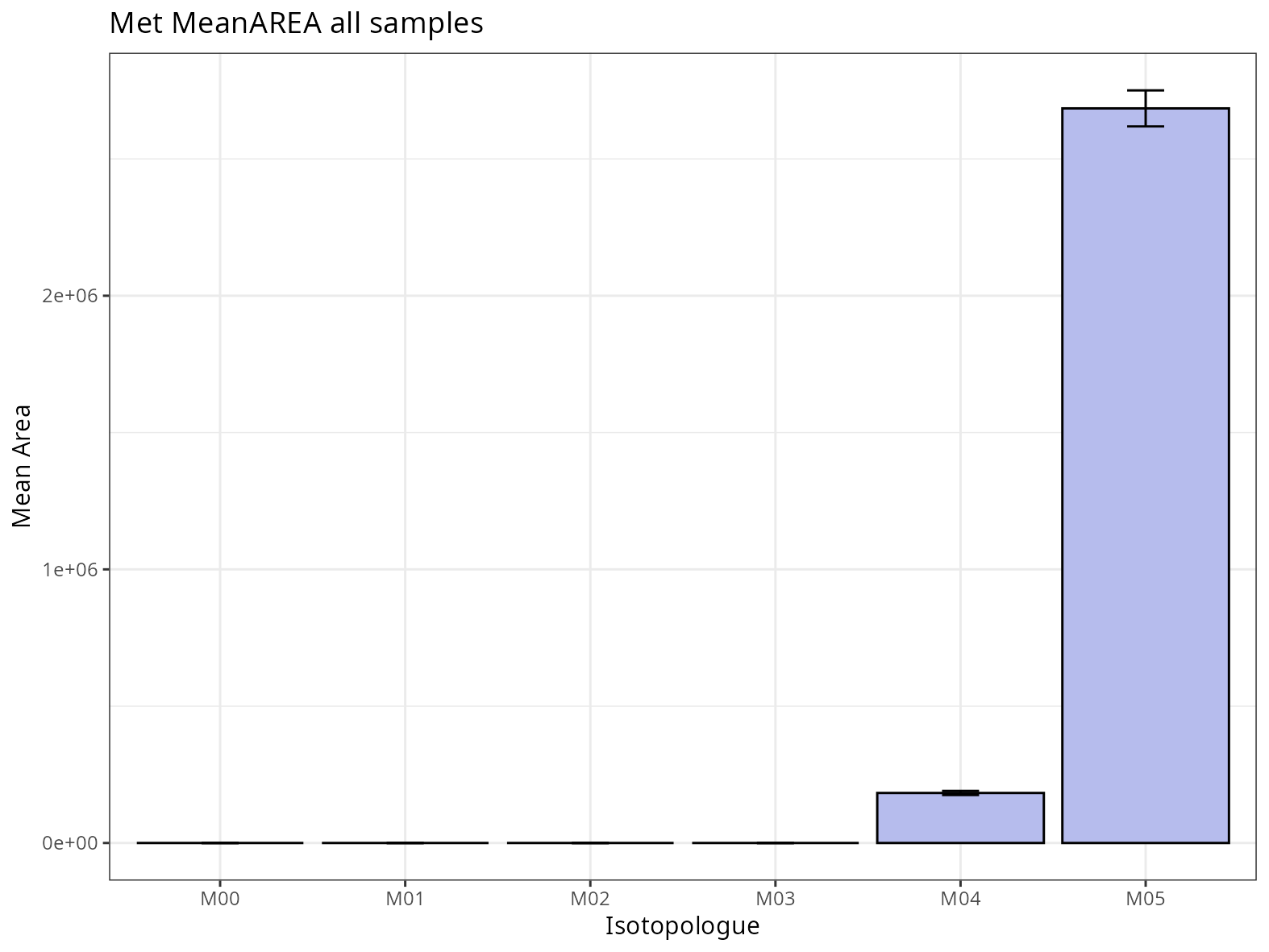

### AREA_AA_Norv.png

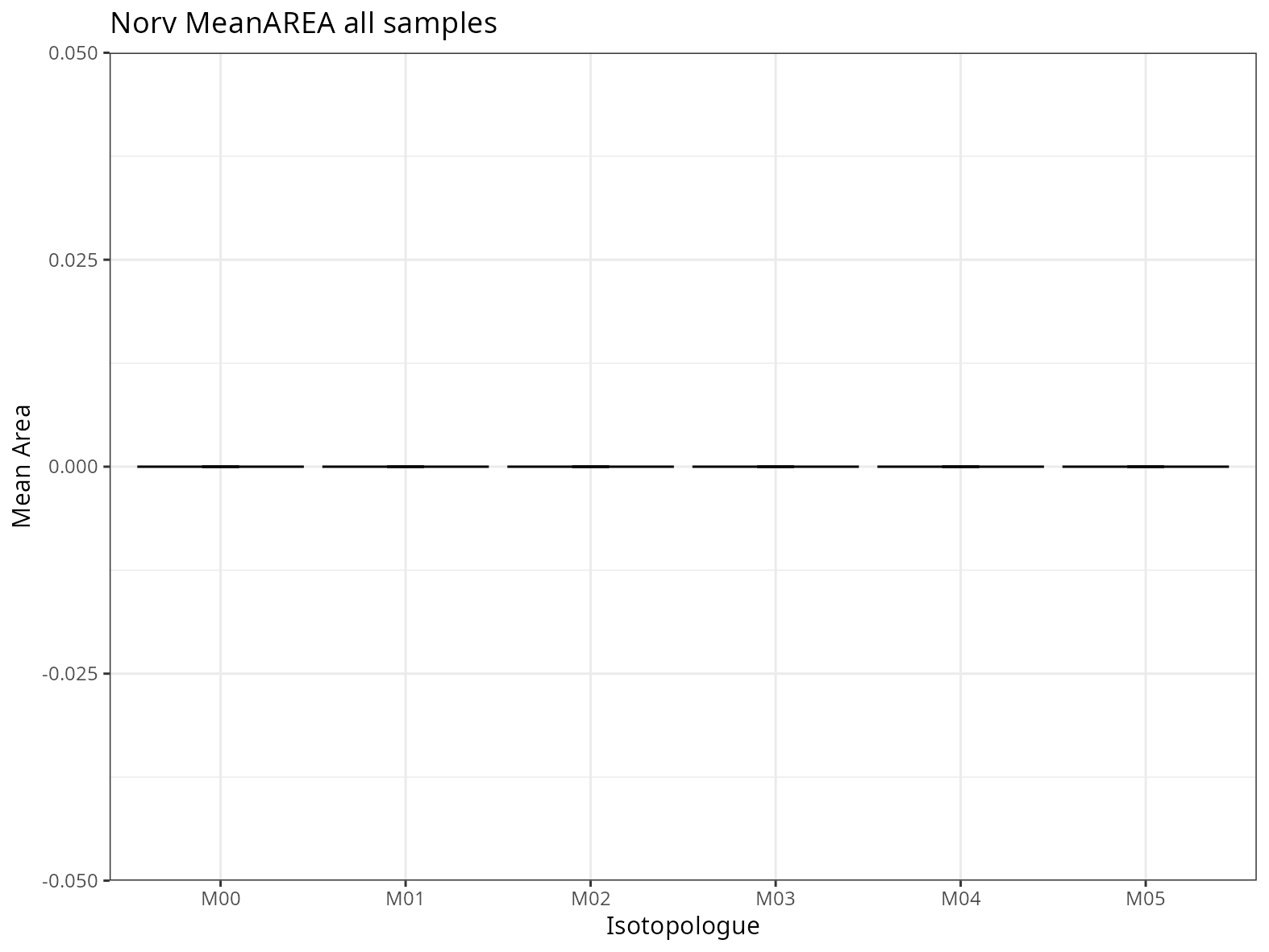

### AREA_AA_OHProline.png

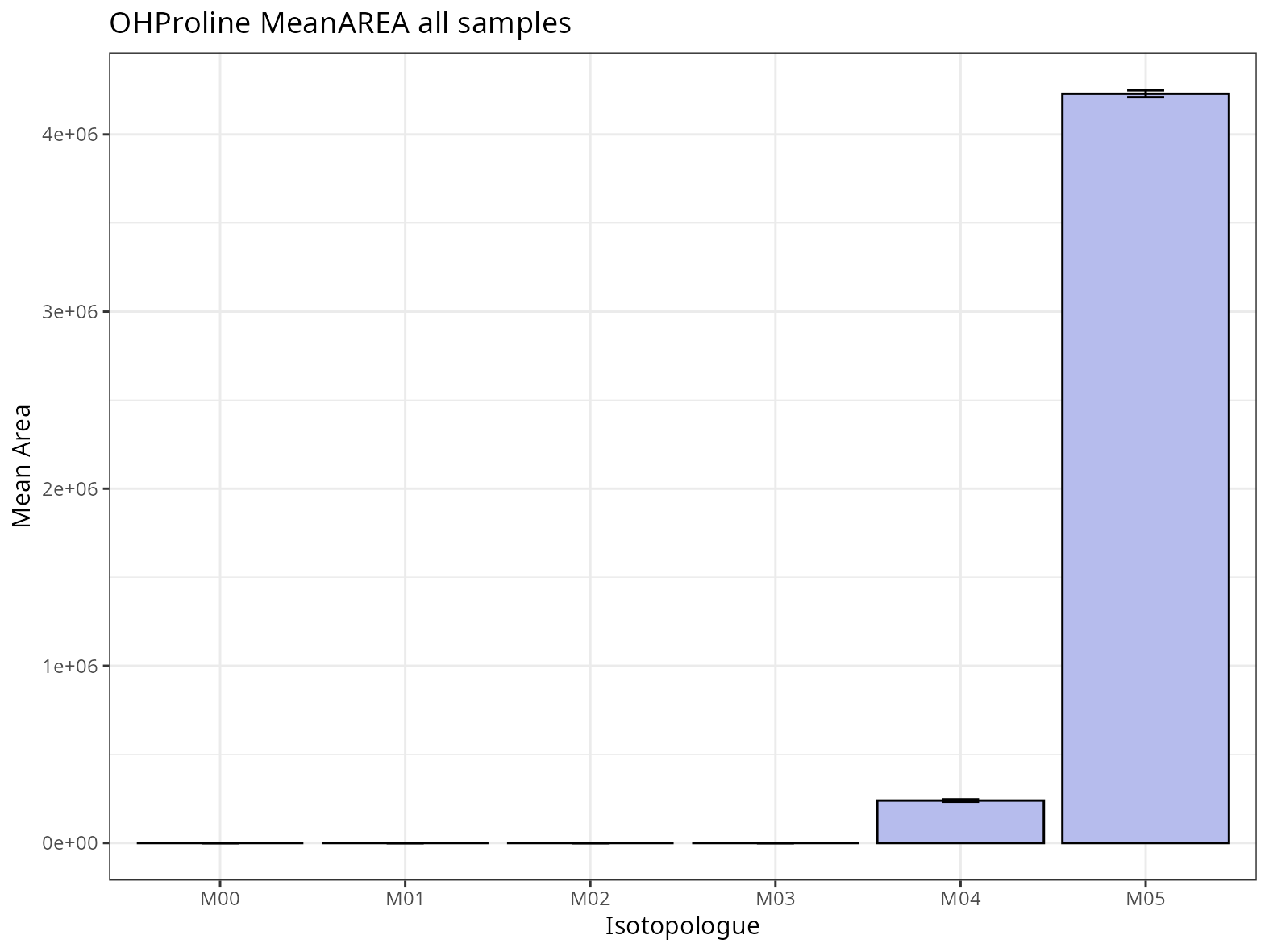

### AREA_AA_Phe.png

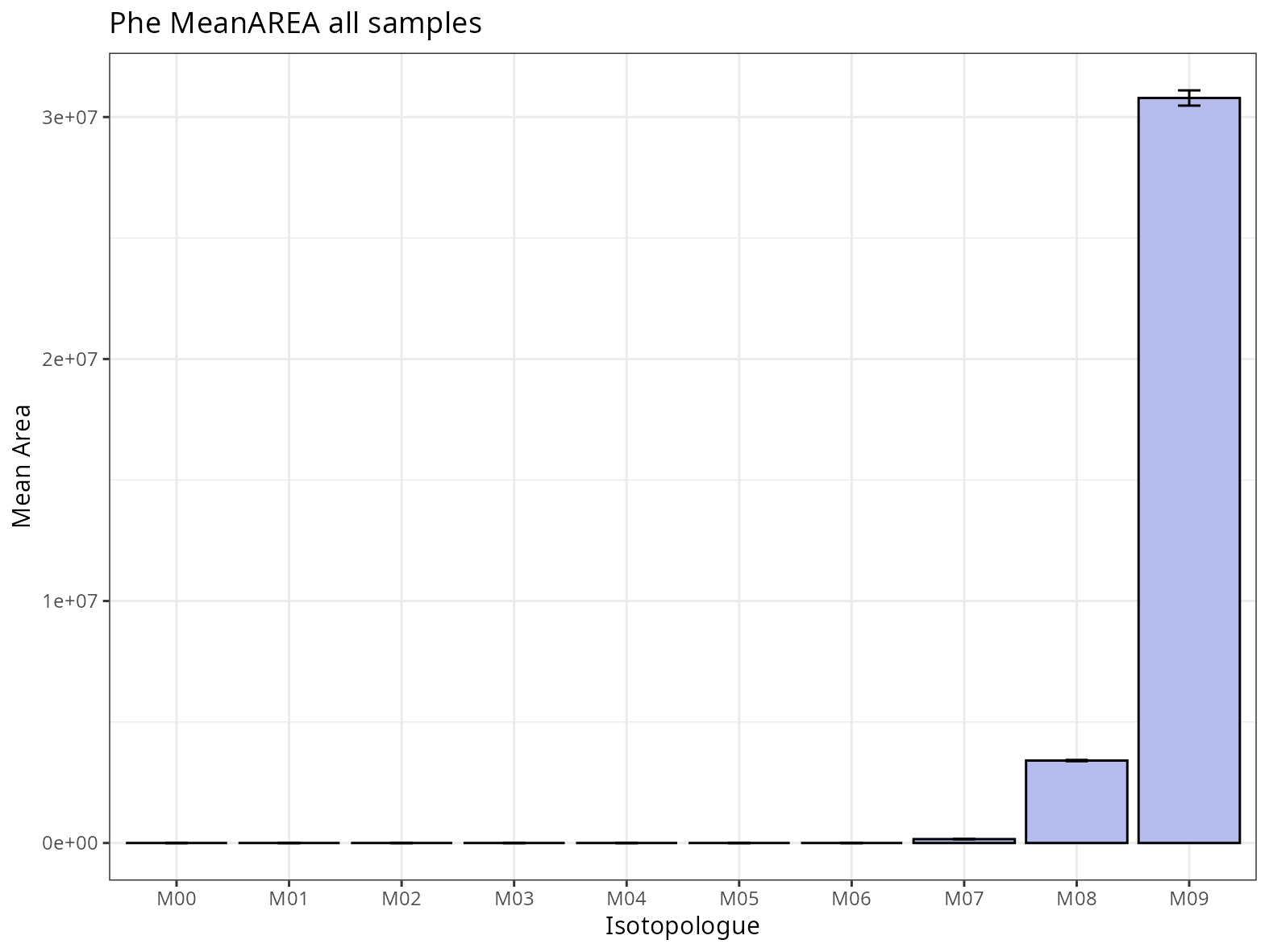

### AREA_AA_Pro.png

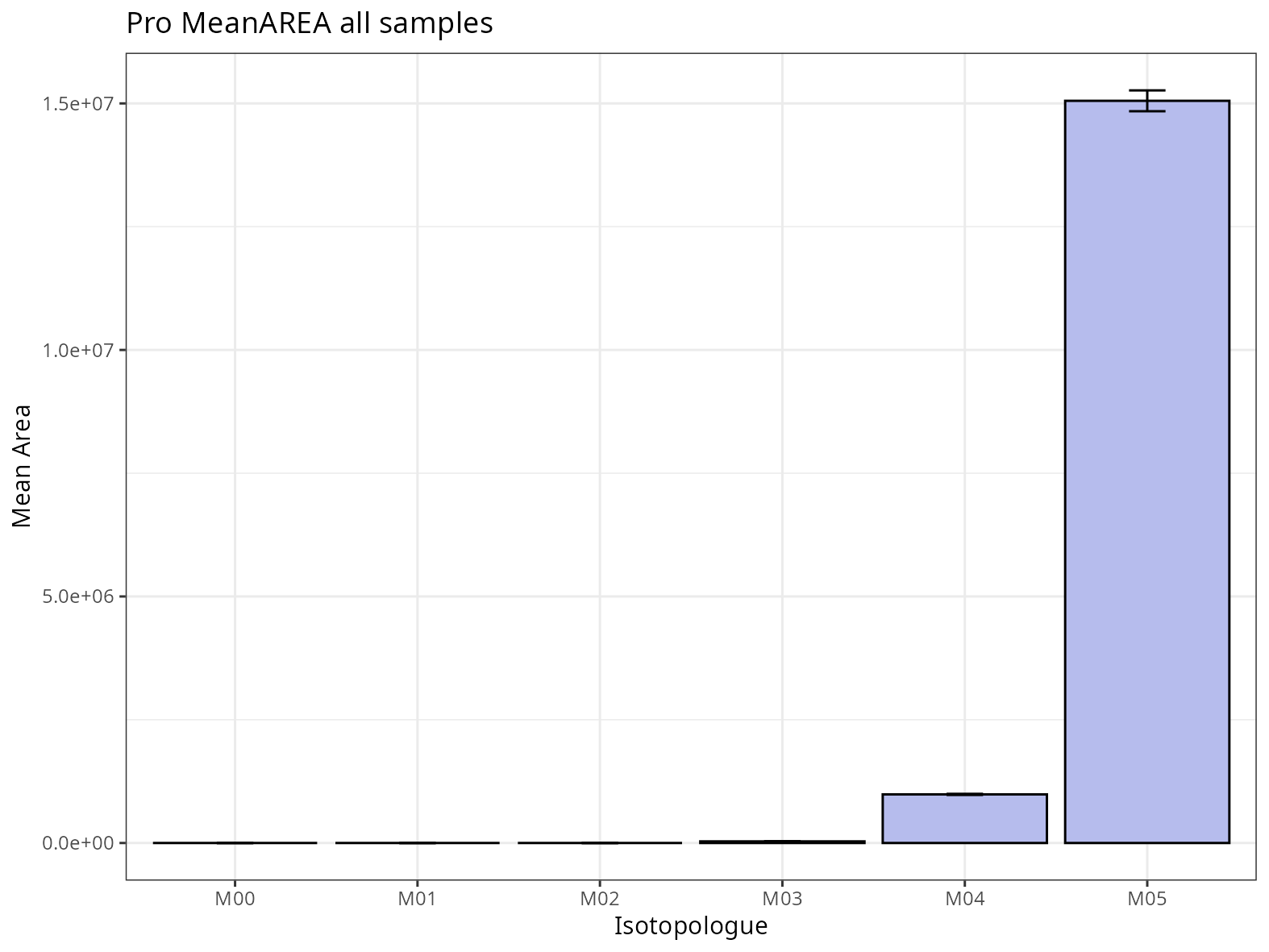

### AREA_AA_Sarcosine.png

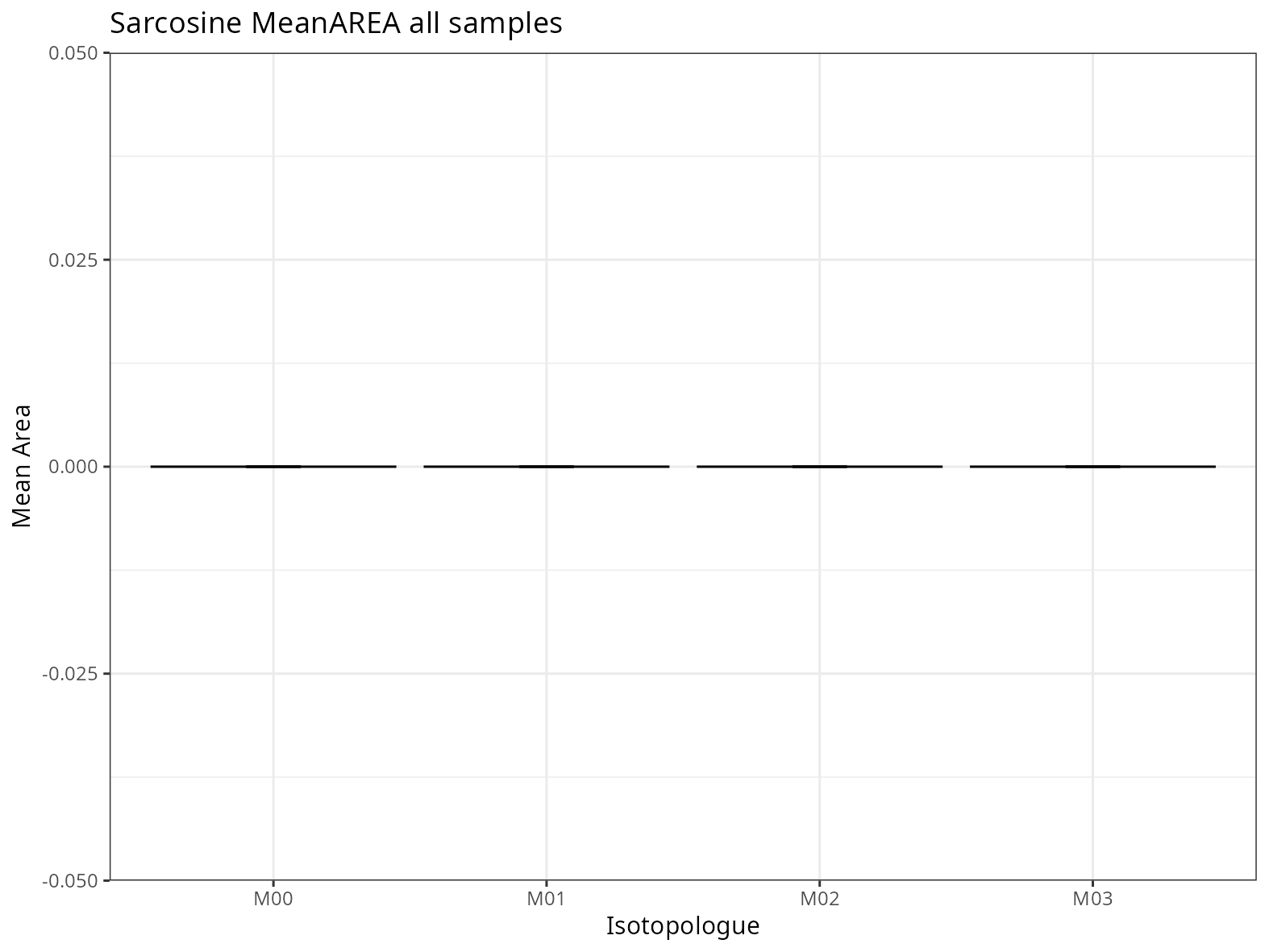

### AREA_AA_Ser.png

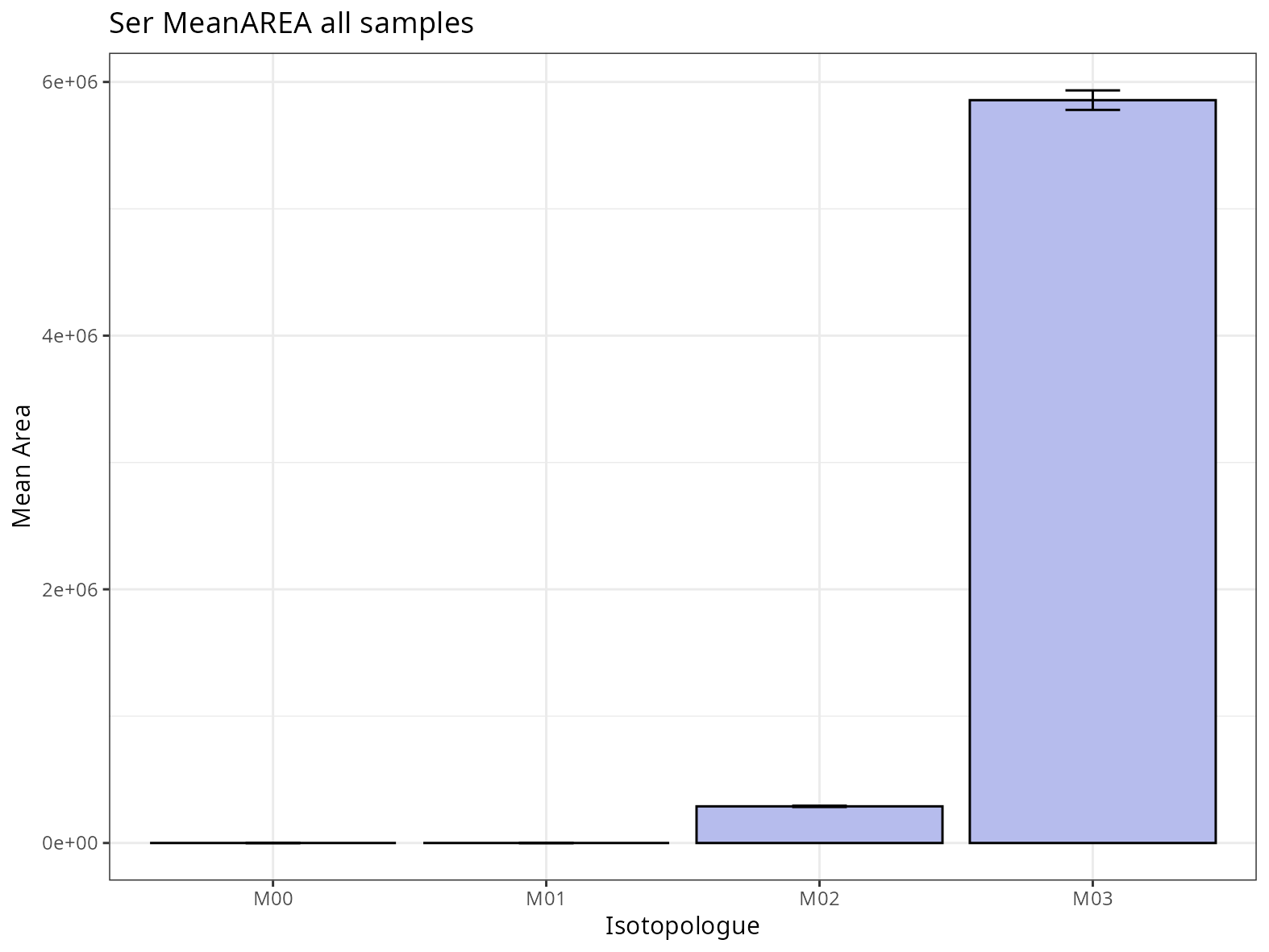

### AREA_AA_Thr.png

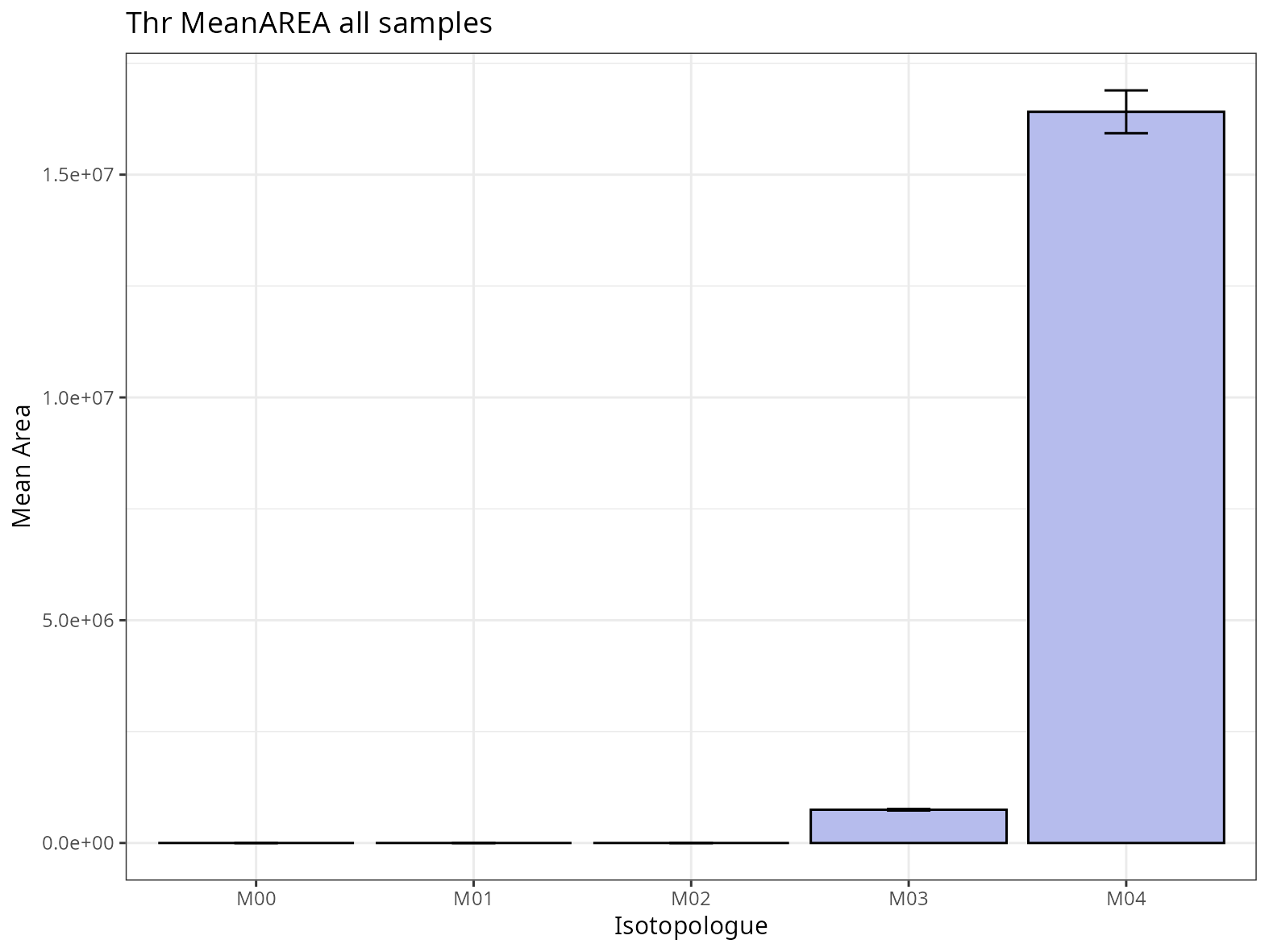

### AREA_AA_Trp.png

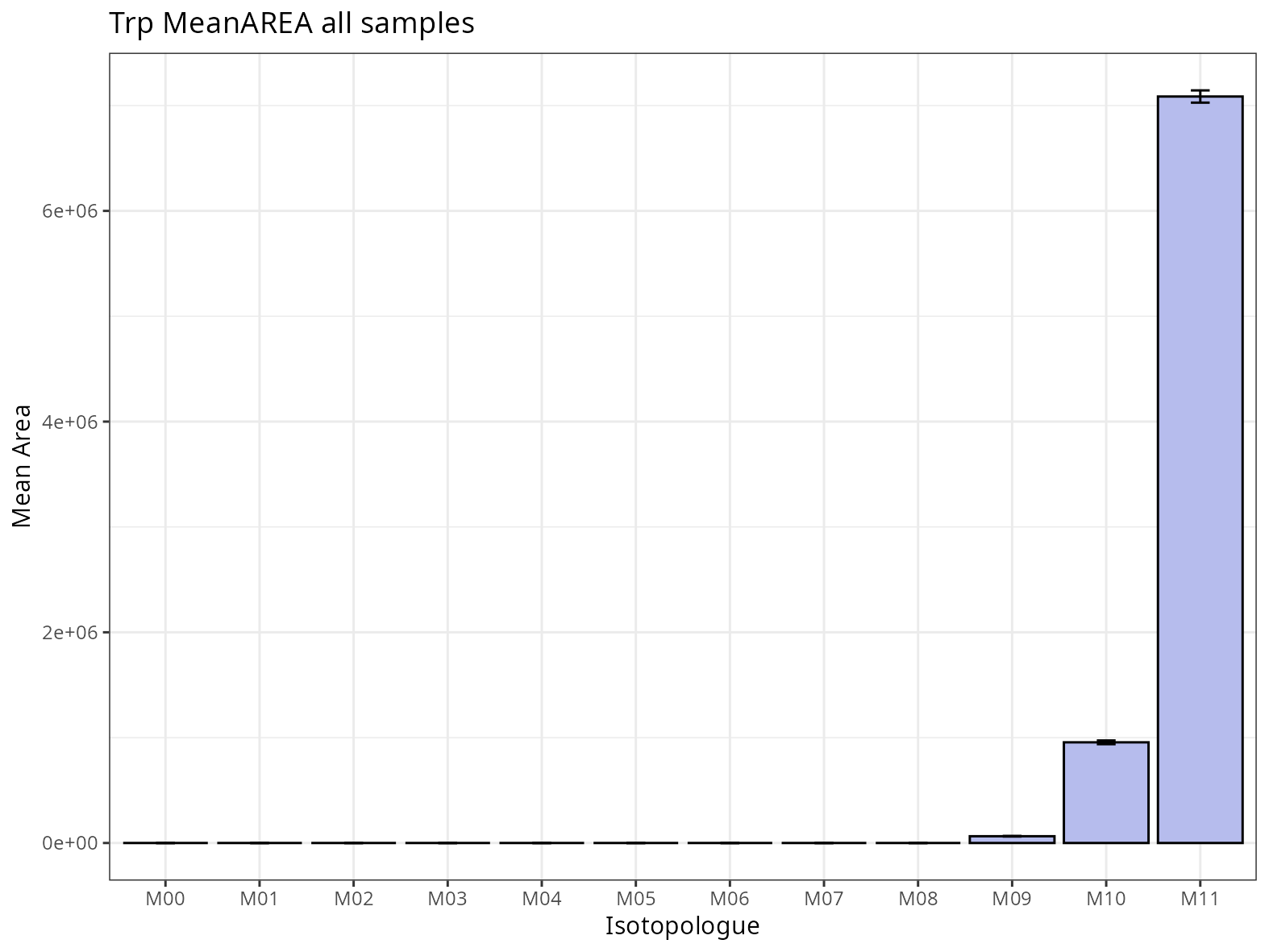

### AREA_AA_Tyr.png

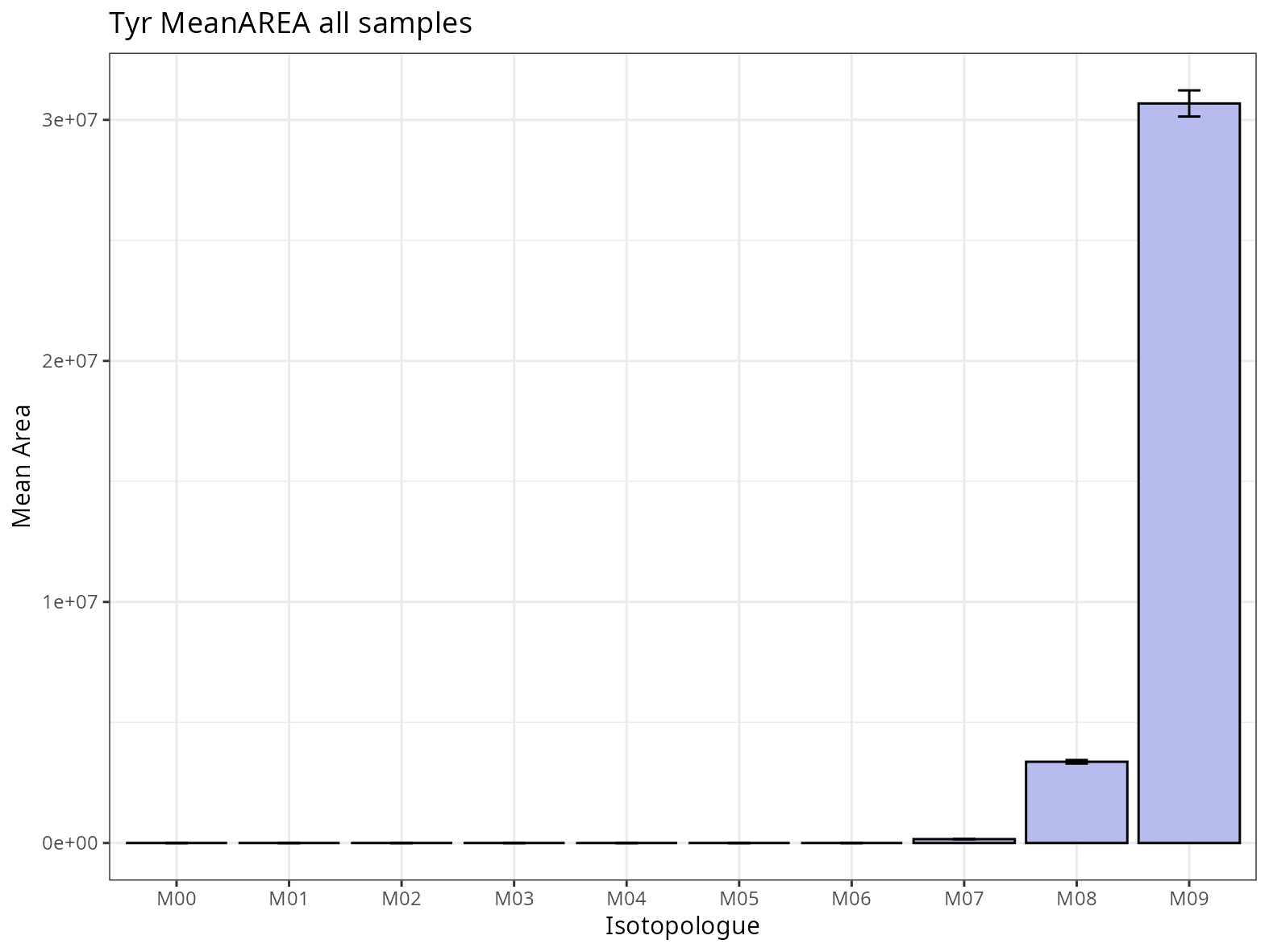

### AREA_AA_Val.png

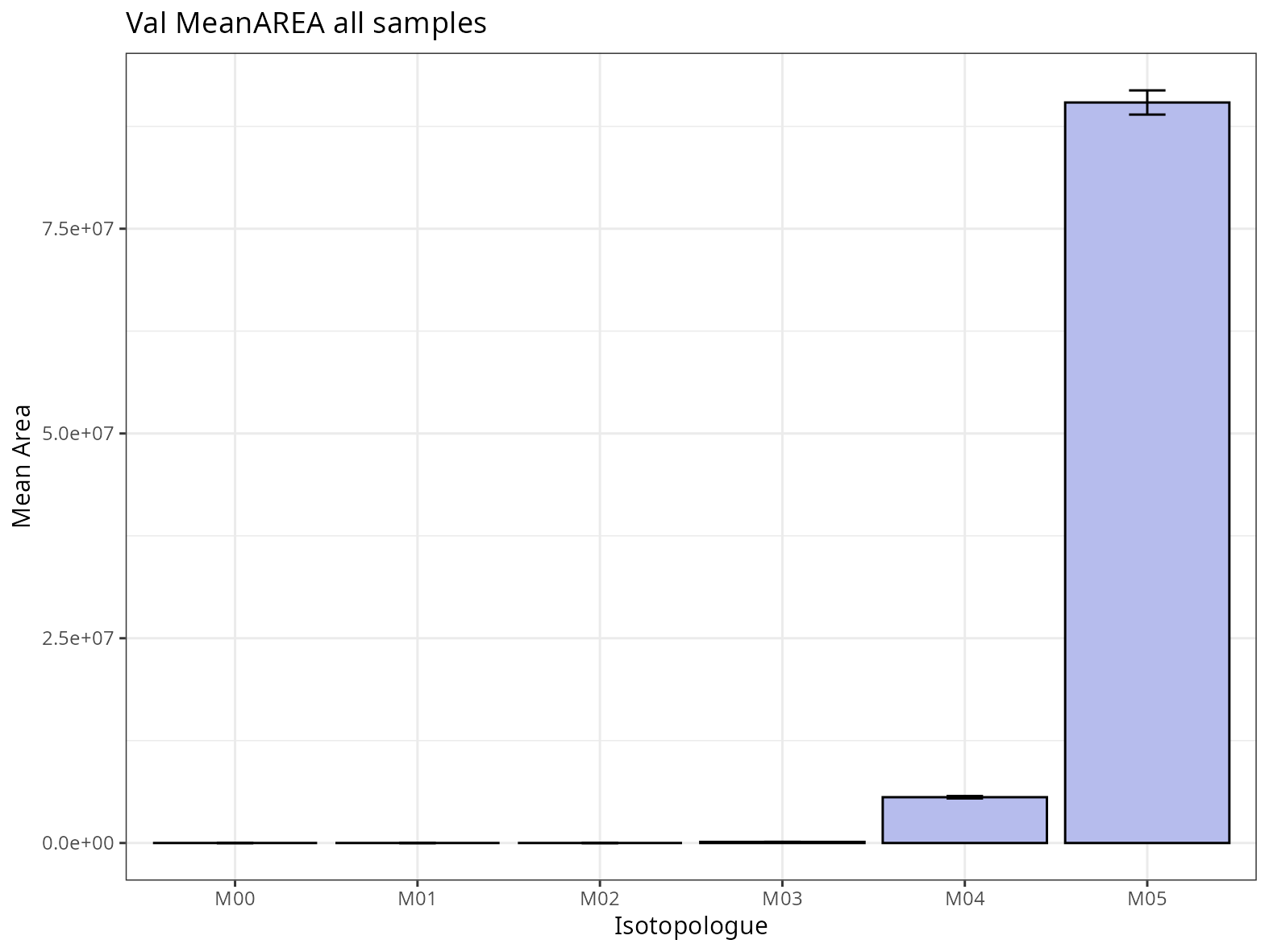

### AREA_Folates pathway_DHF.png

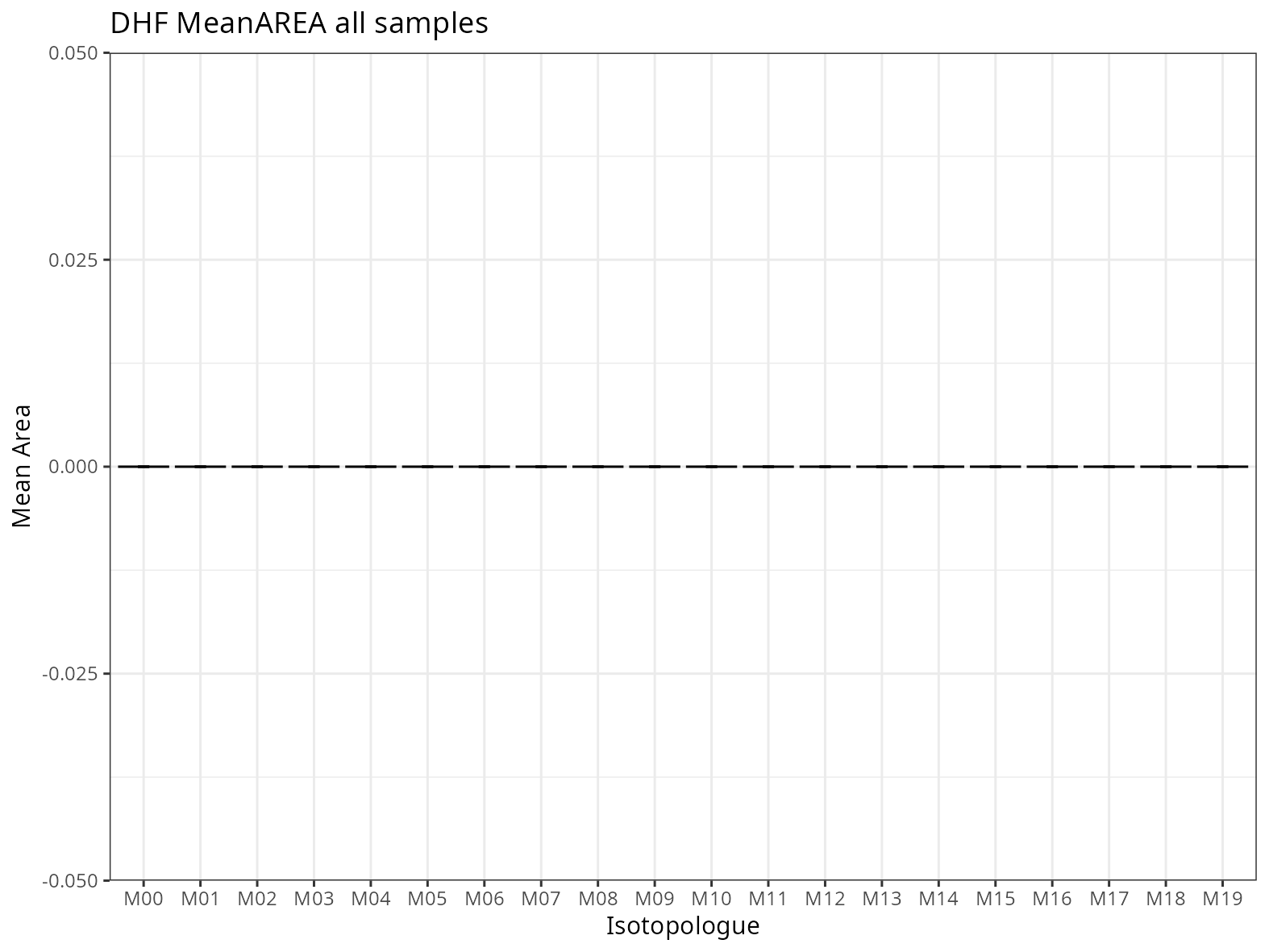

### AREA_Folates pathway_Folate.png

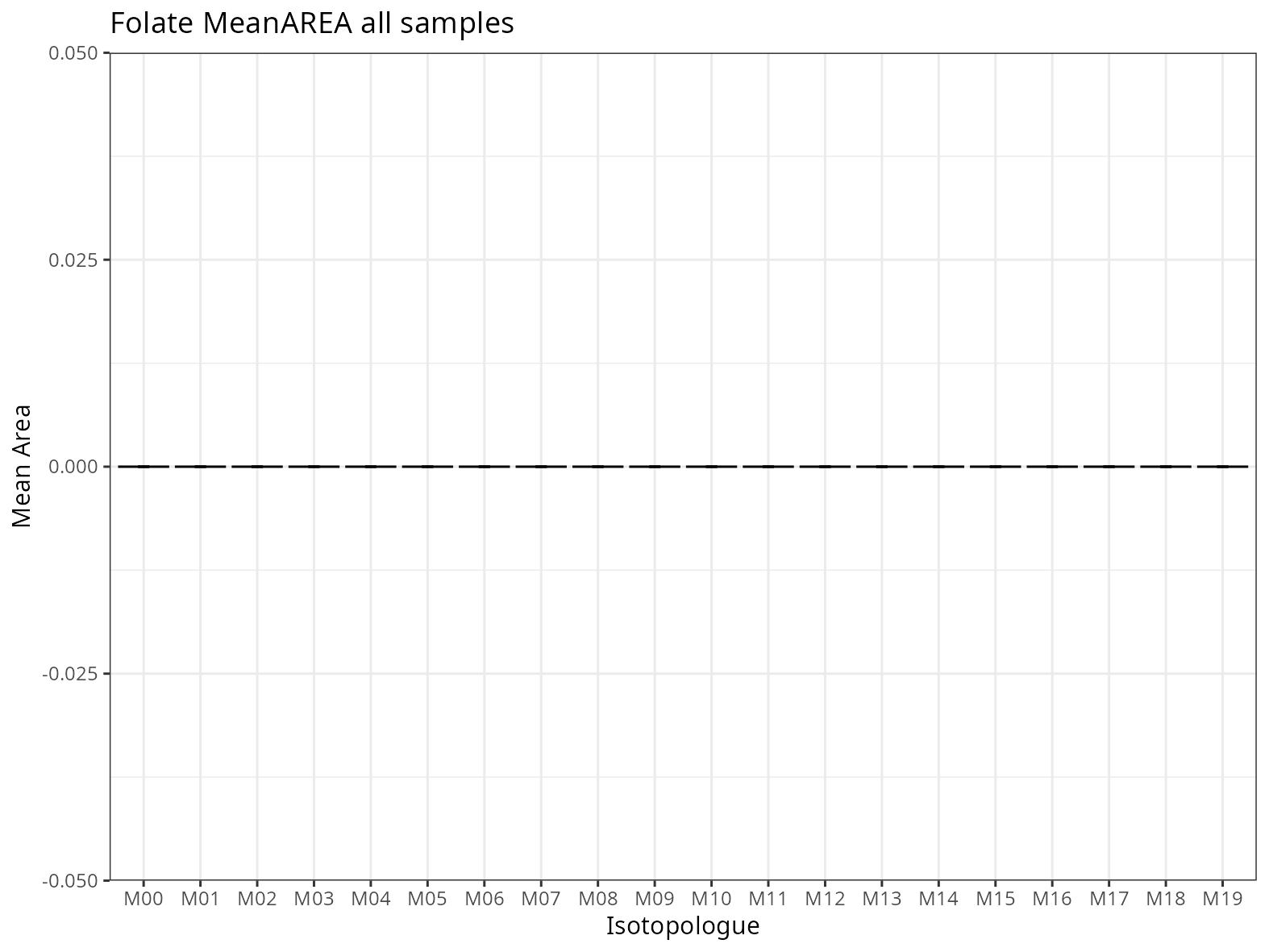

### AREA_Folates pathway_meTHF.png

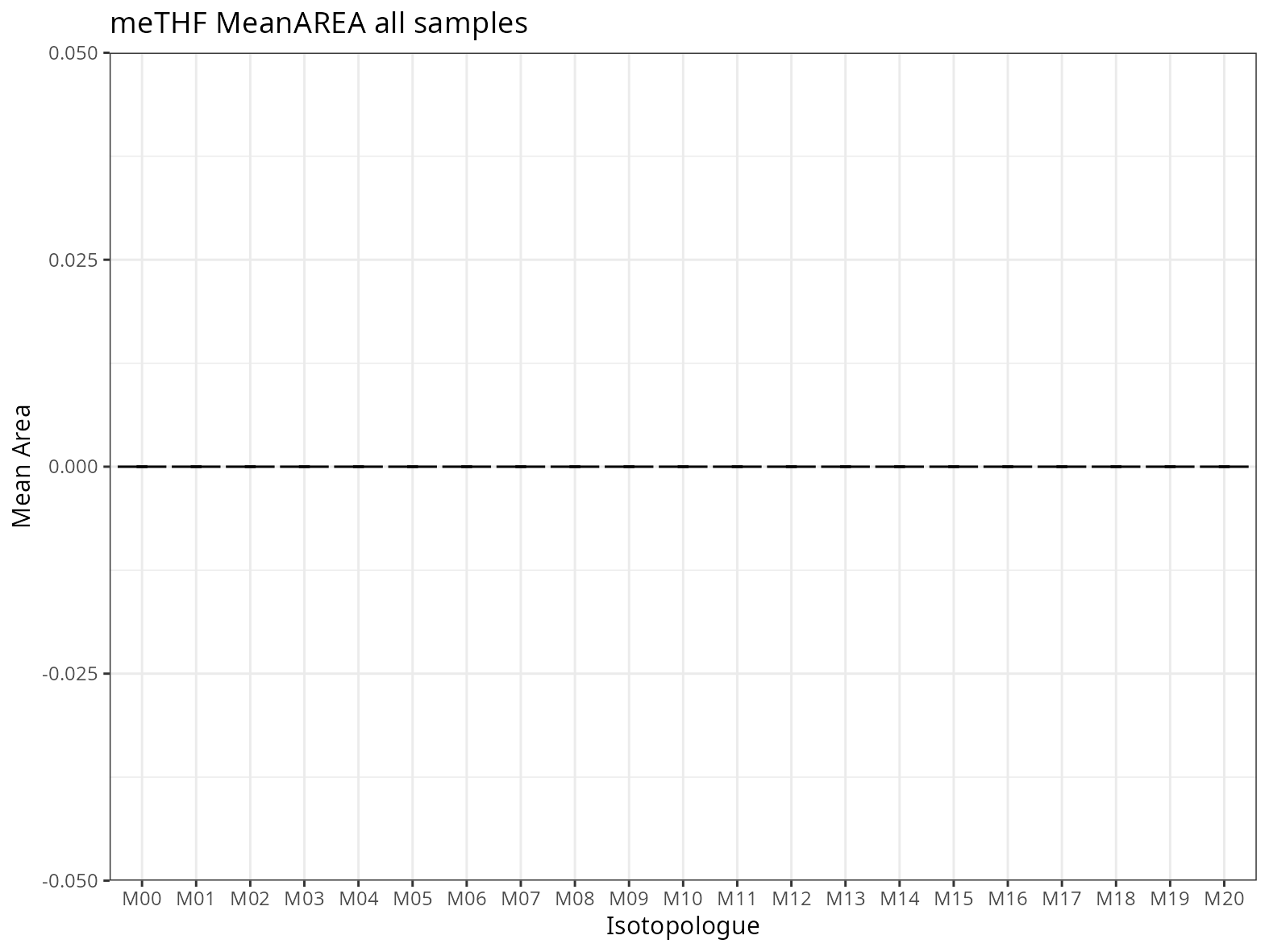

### AREA_Folates pathway_mnTHF.png

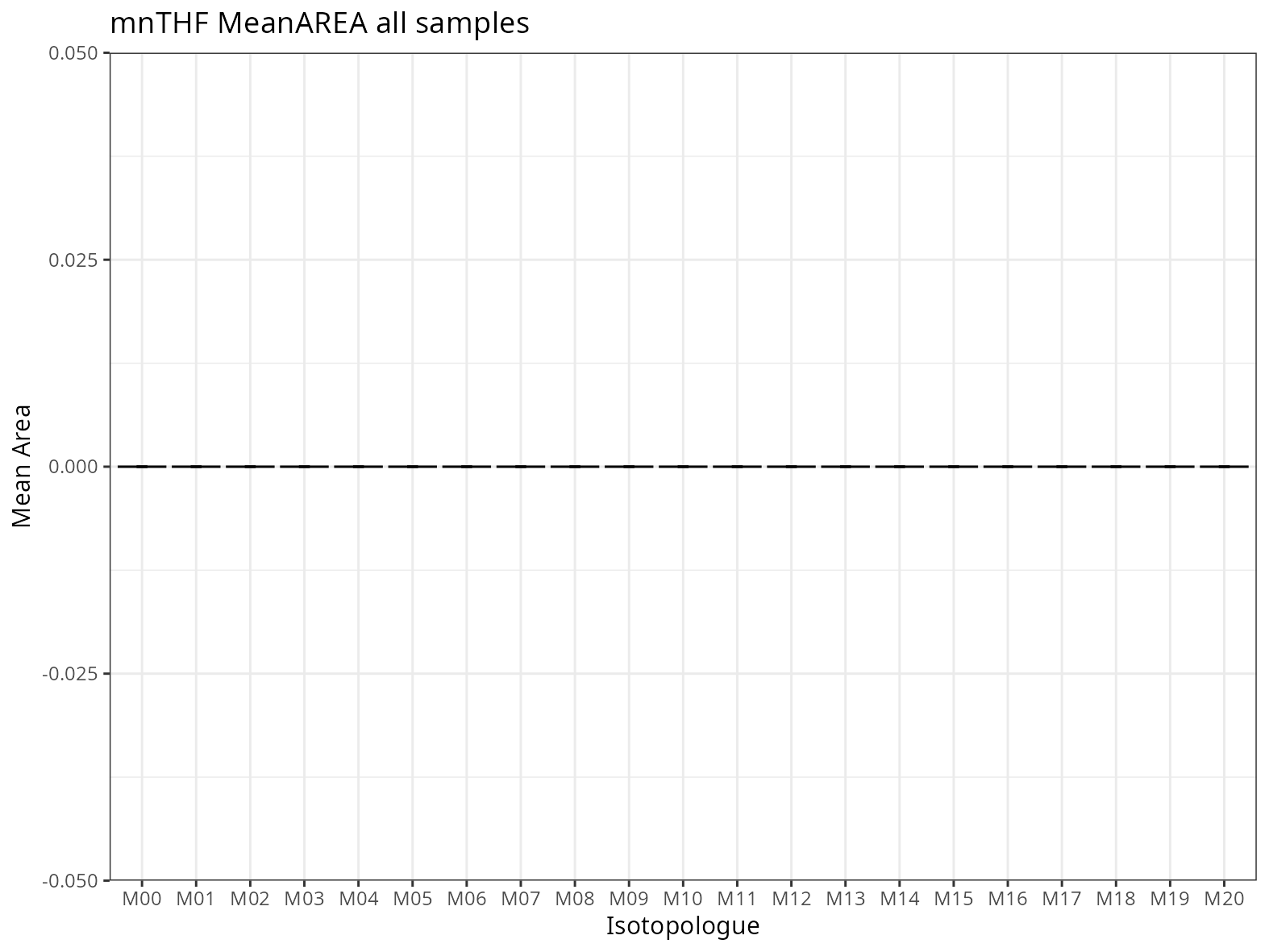

### AREA_Folates pathway_mTHF.png

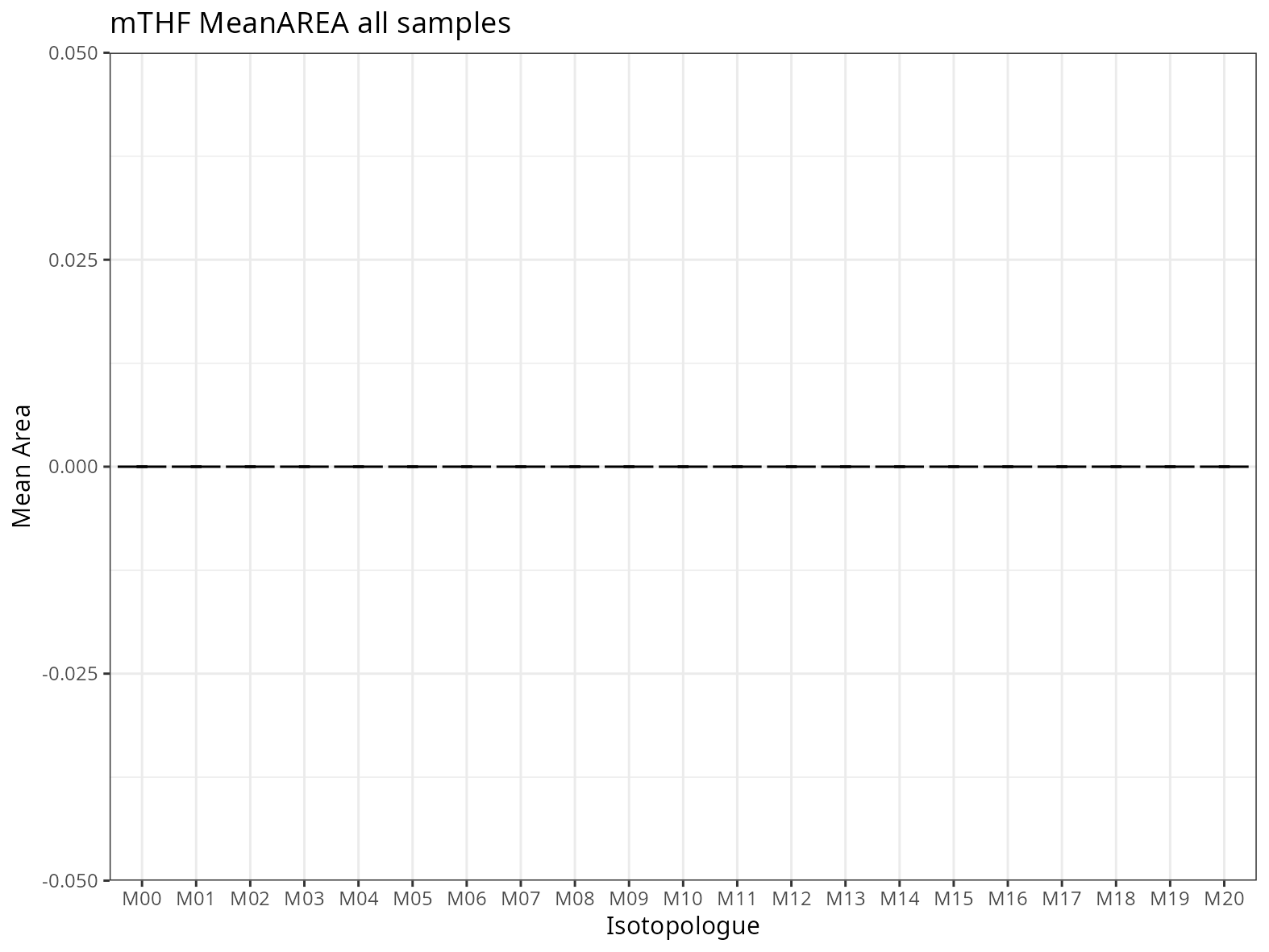

### AREA_Folates pathway_THF.png

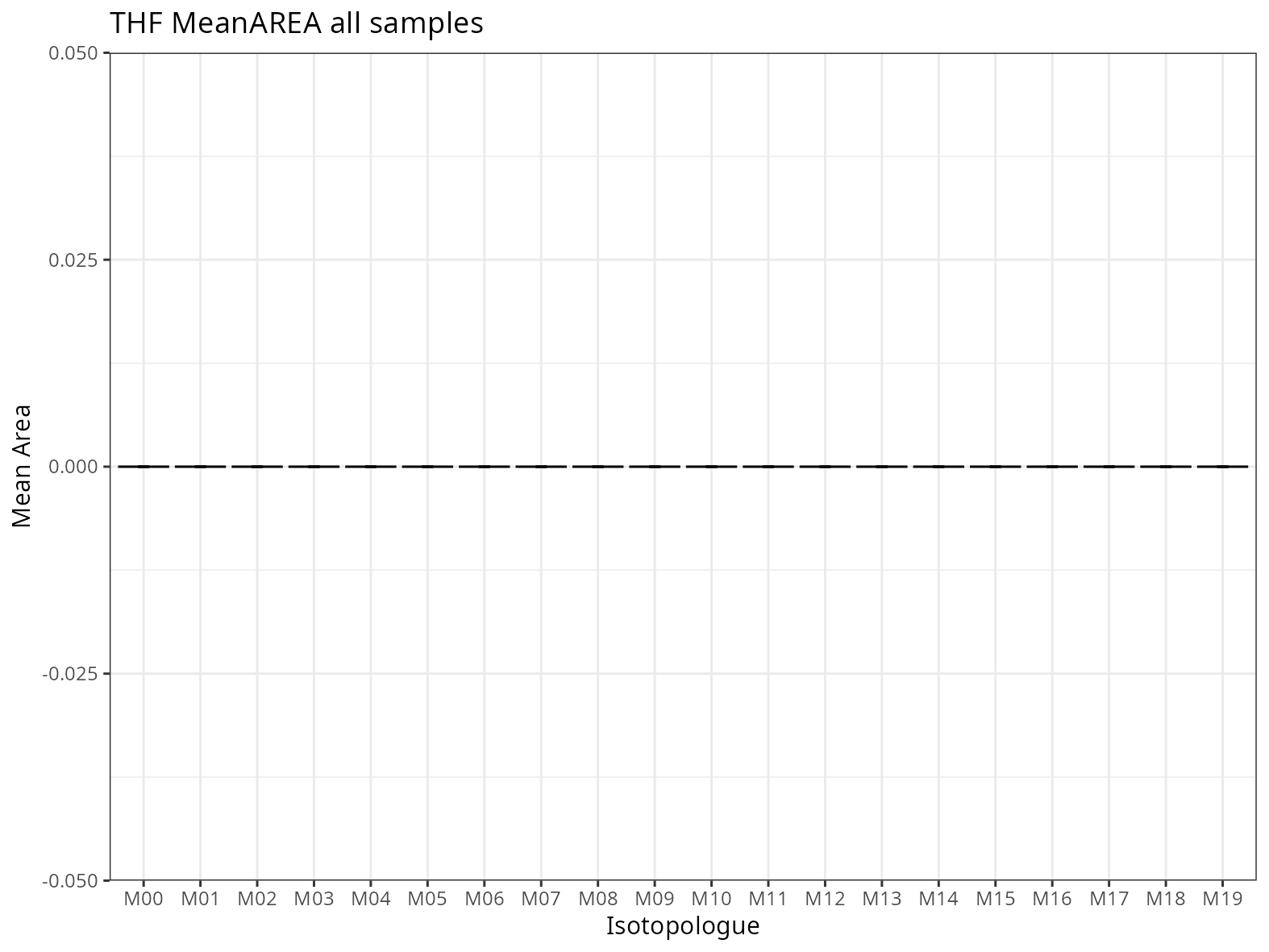

### AREA_Met Cycle_CSH.png

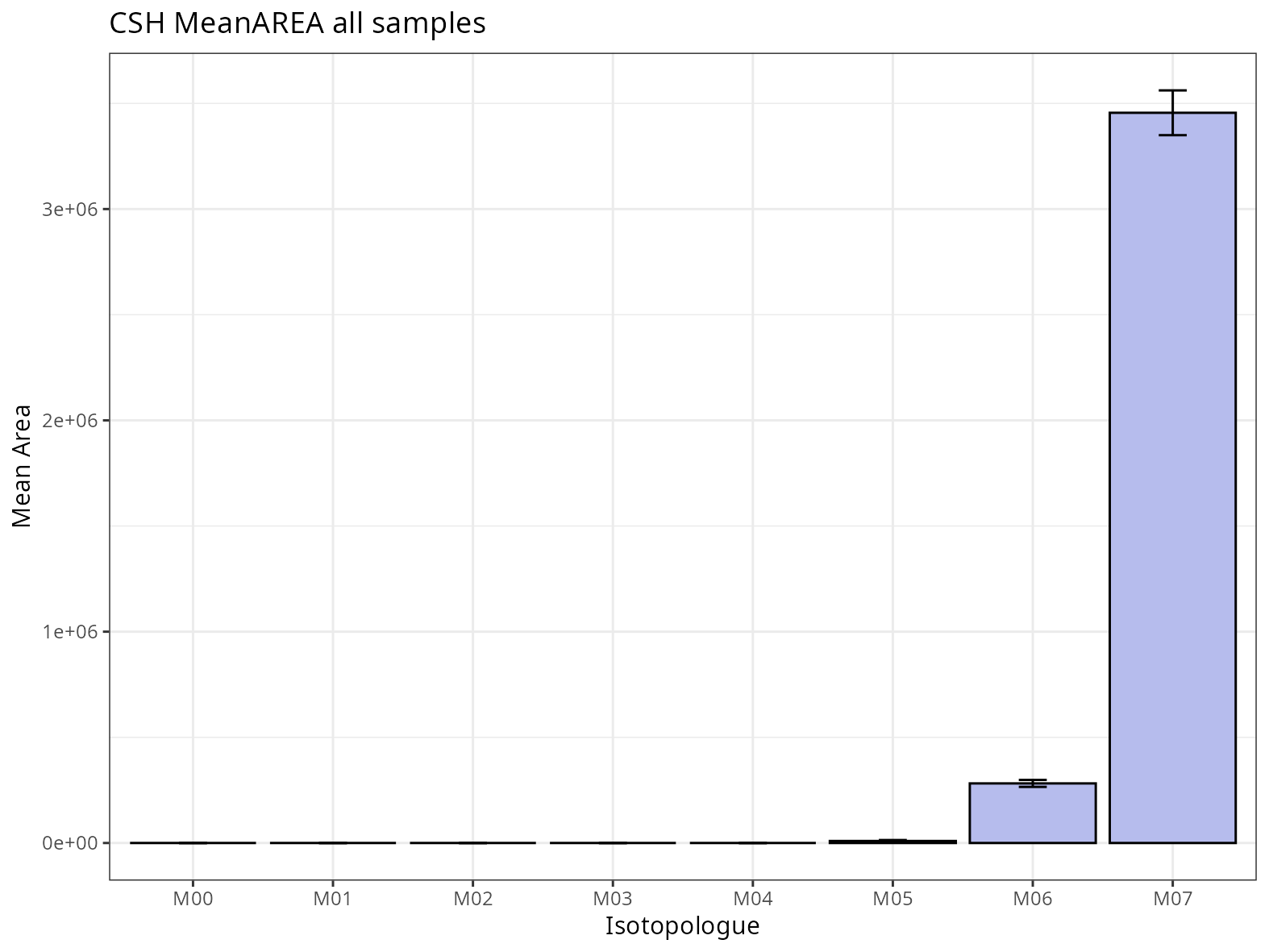

### AREA_Met Cycle_GABA.png

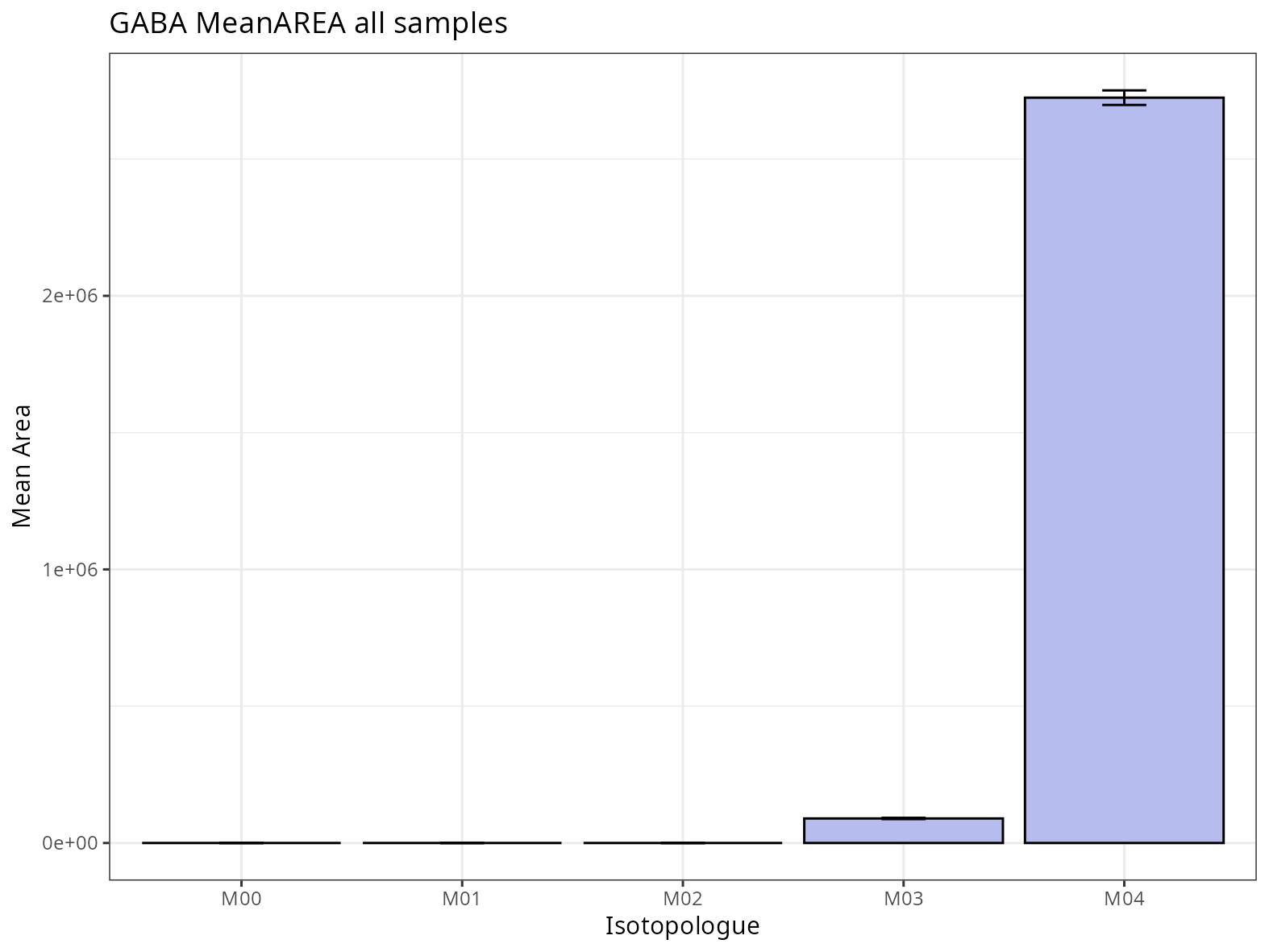

### AREA_Met Cycle_GSH.png

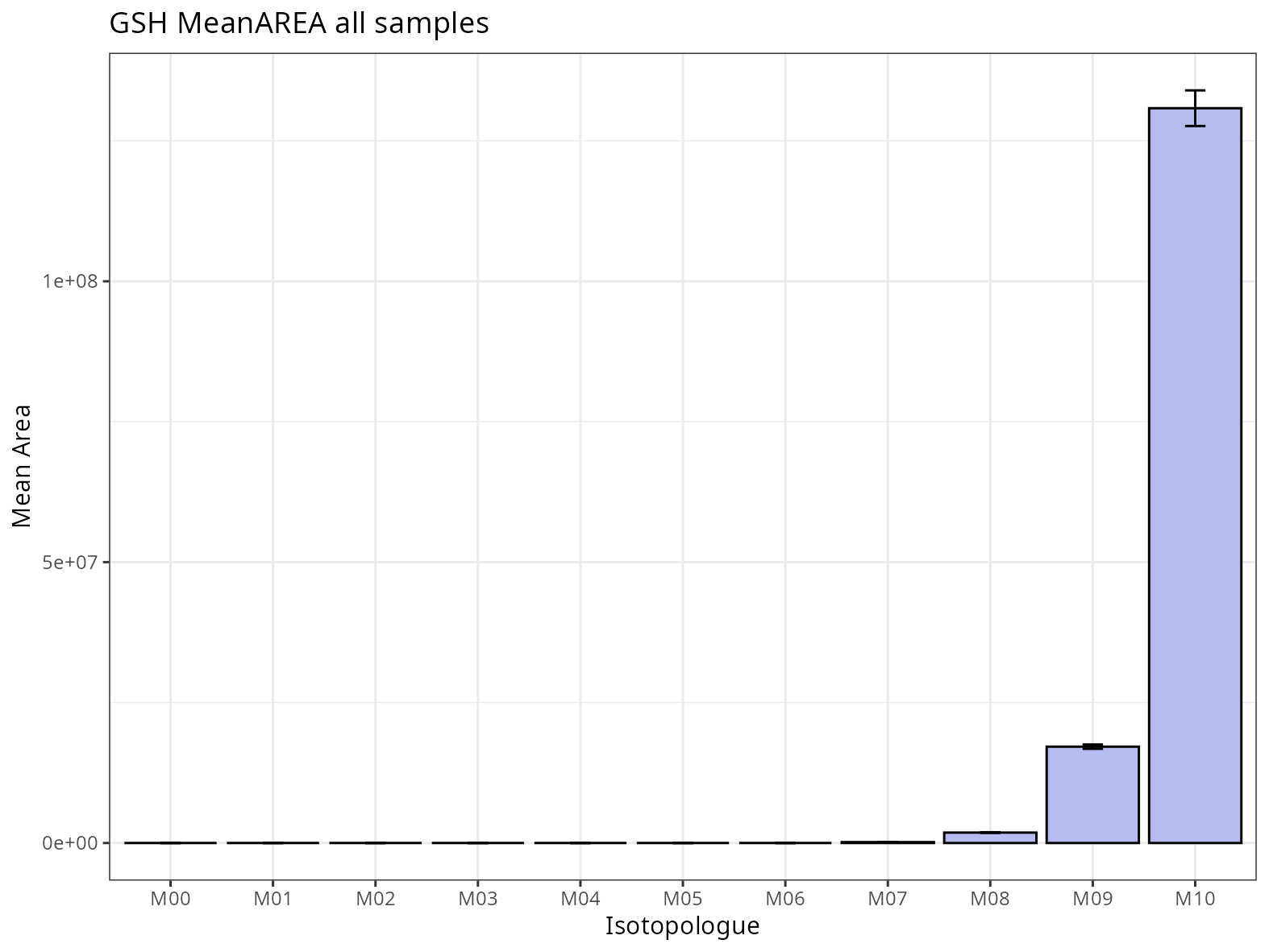

### AREA_Met Cycle_GSSG.png

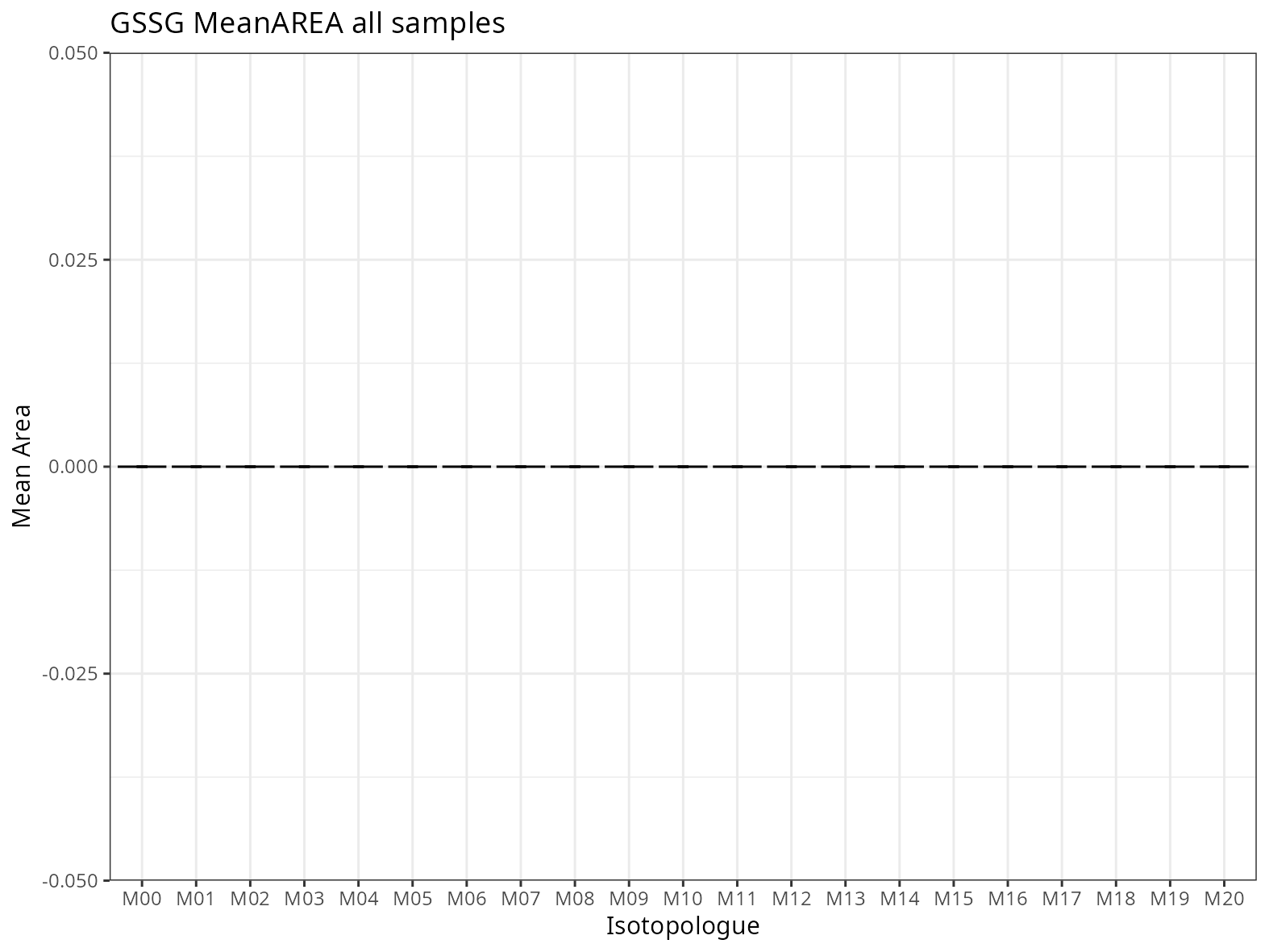

### AREA_Met Cycle_HomoCys.png

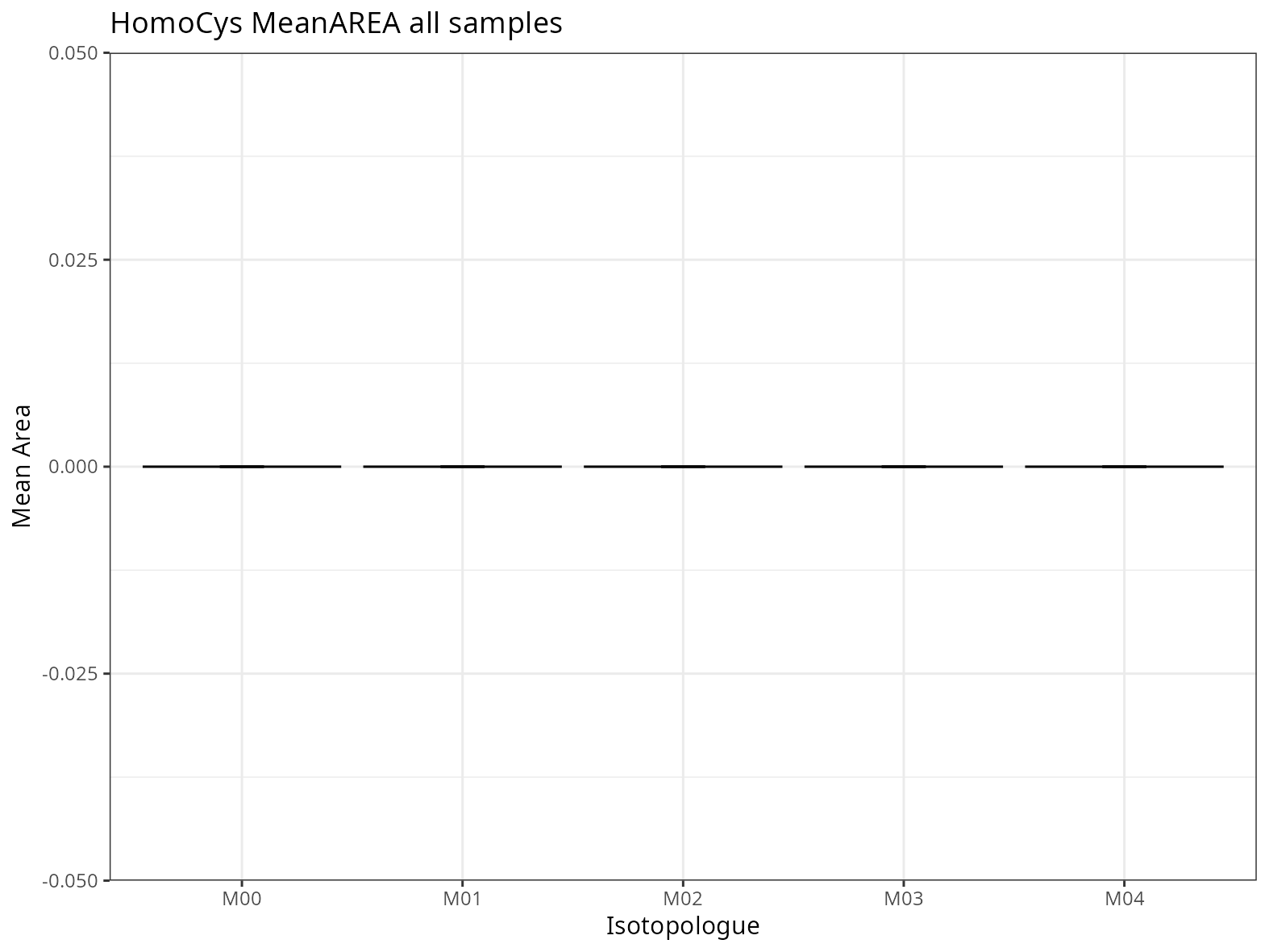

### AREA_Met Cycle_Hypotaurine.png

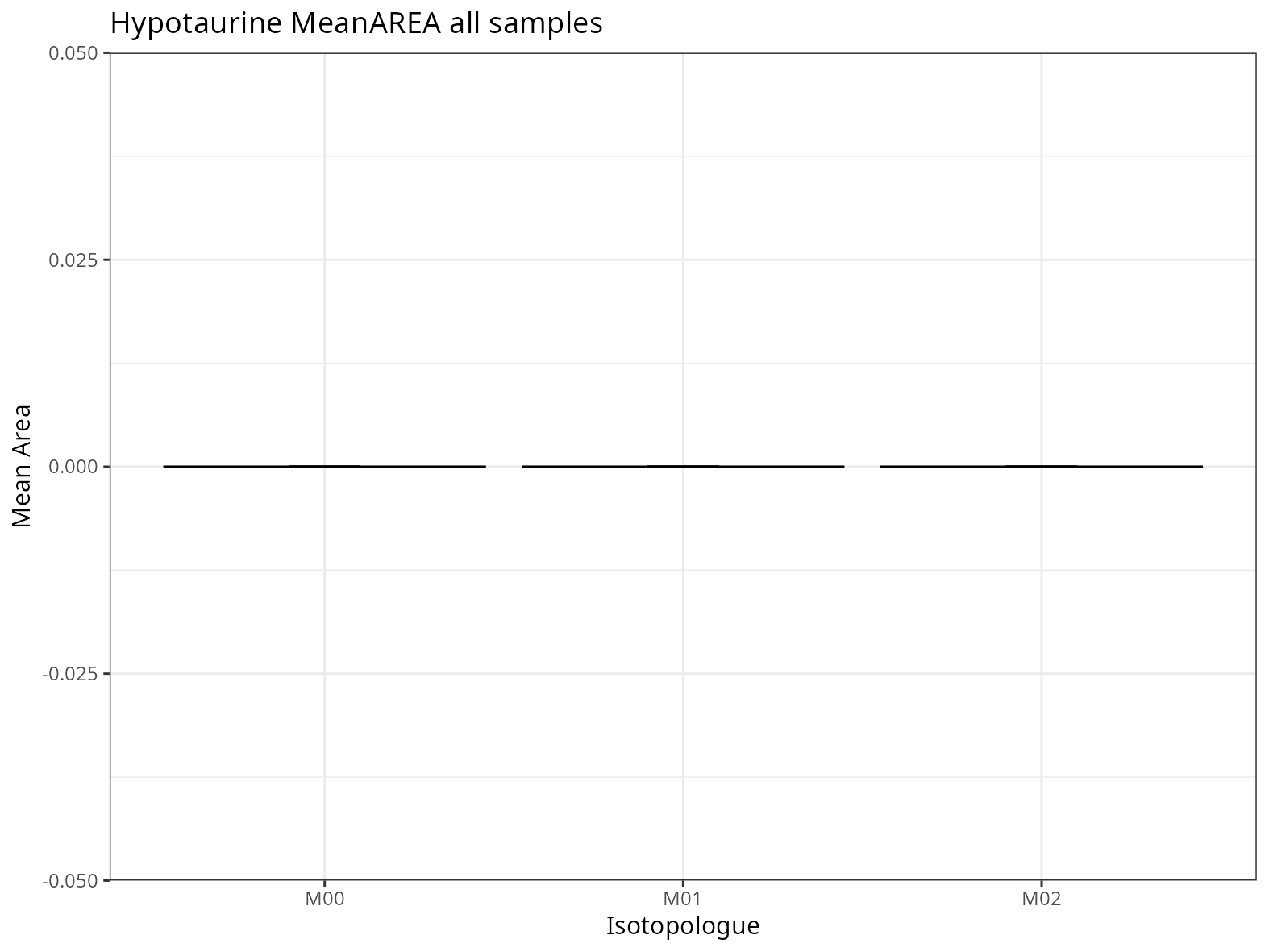

### AREA_Met Cycle_SAH.png

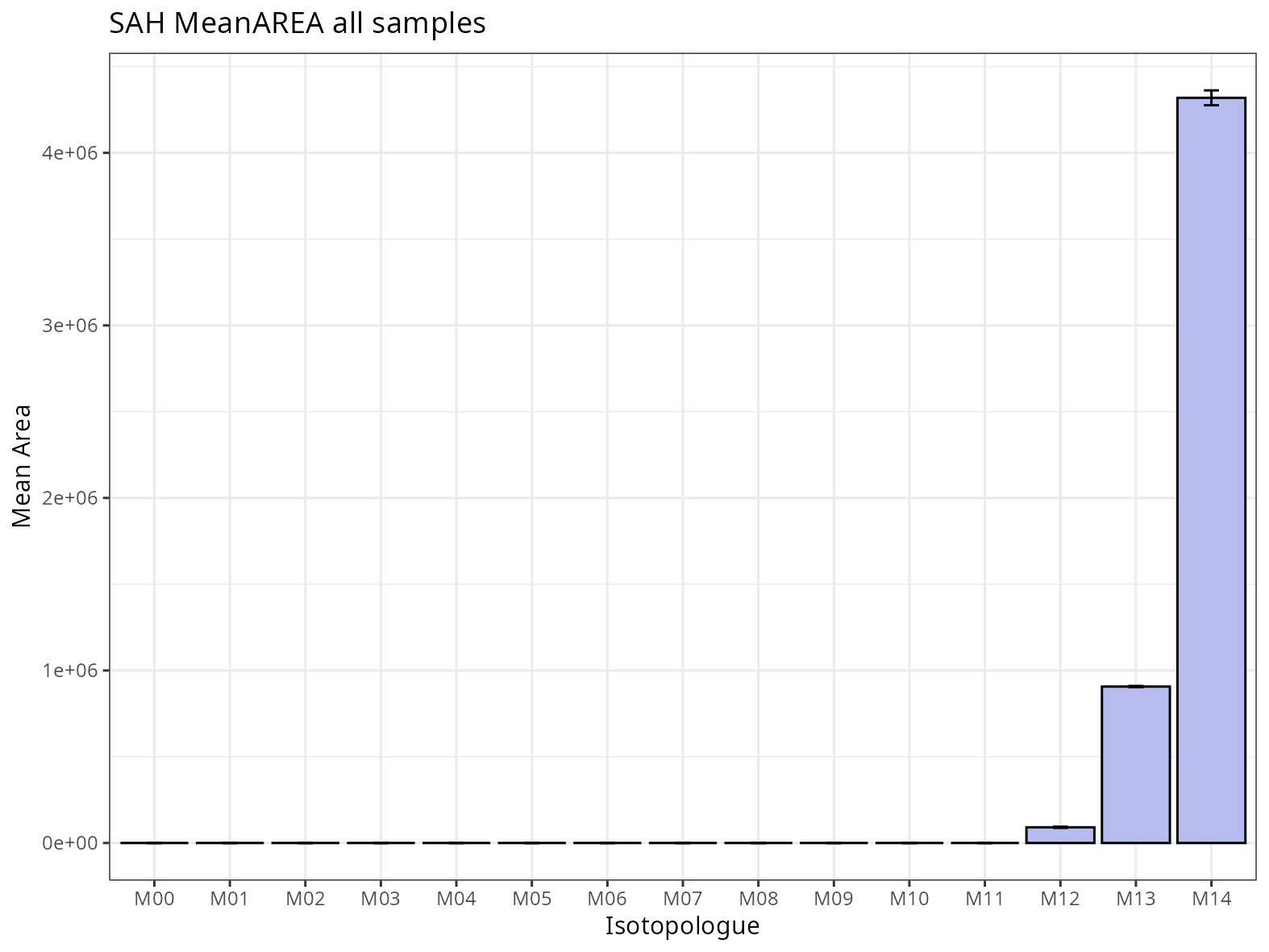

### AREA_Met Cycle_SAM.png

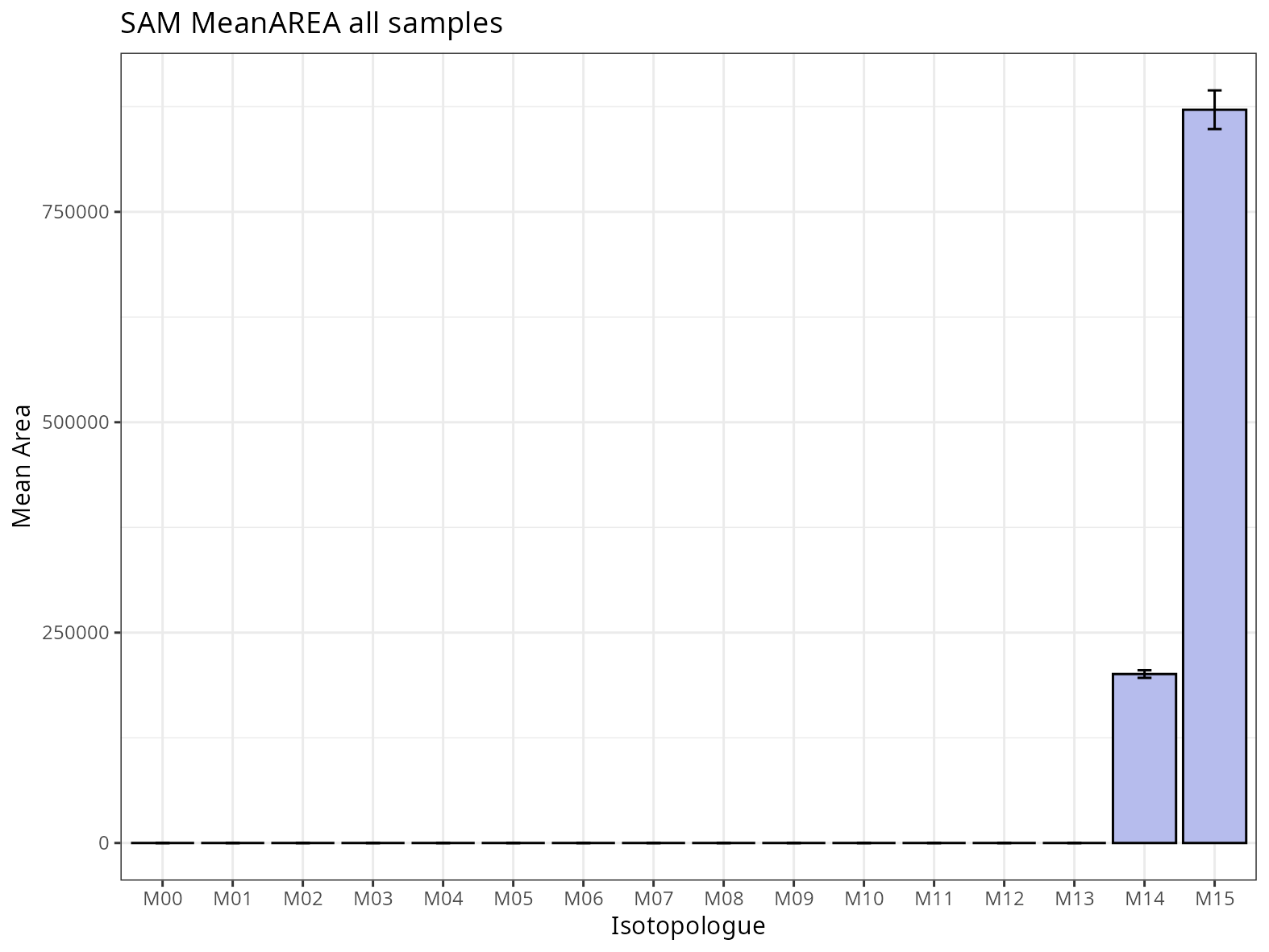

### AREA_Met Cycle_Taurine.png

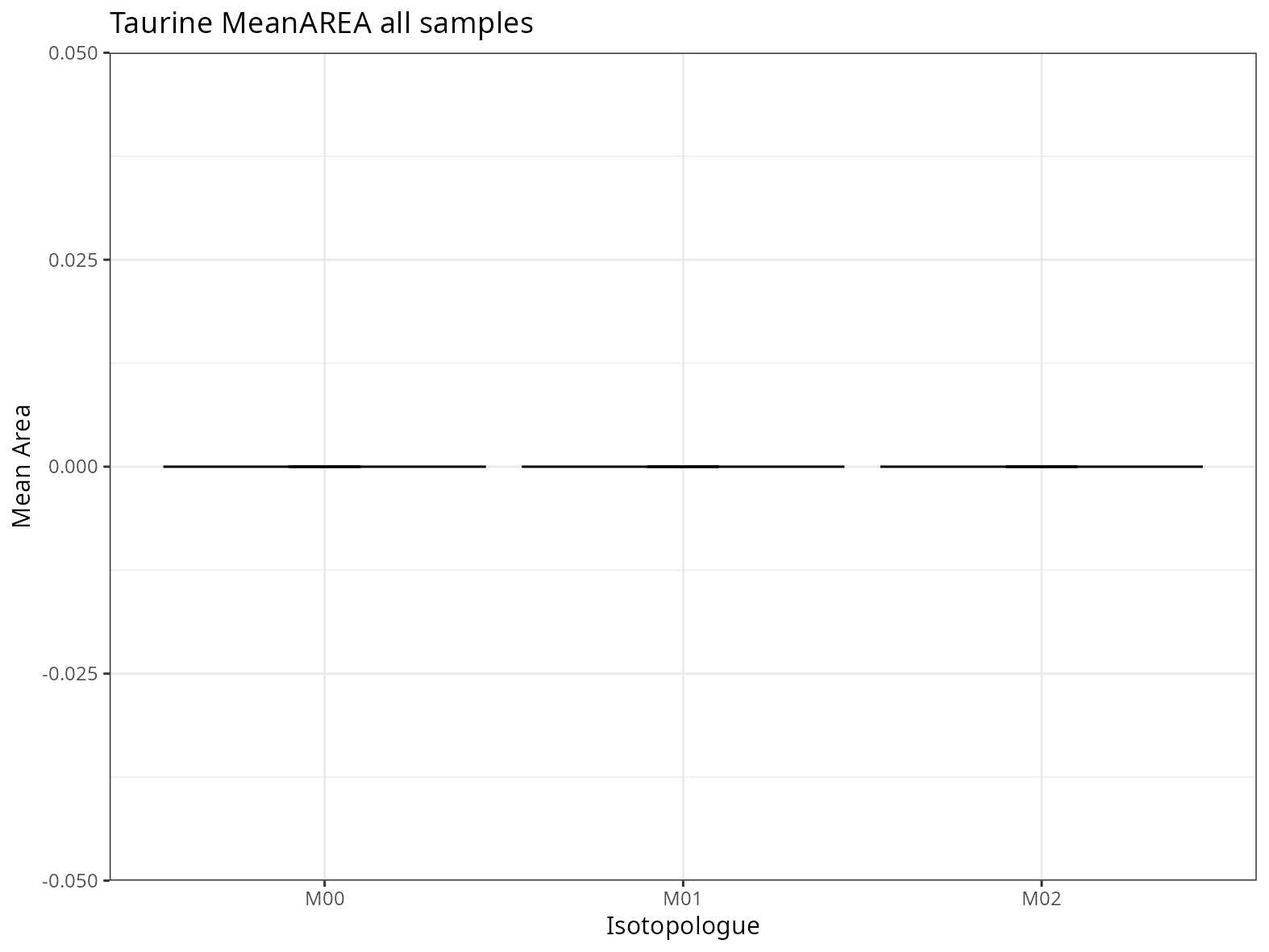

### AREA_NoClass_3HMGCoA.png

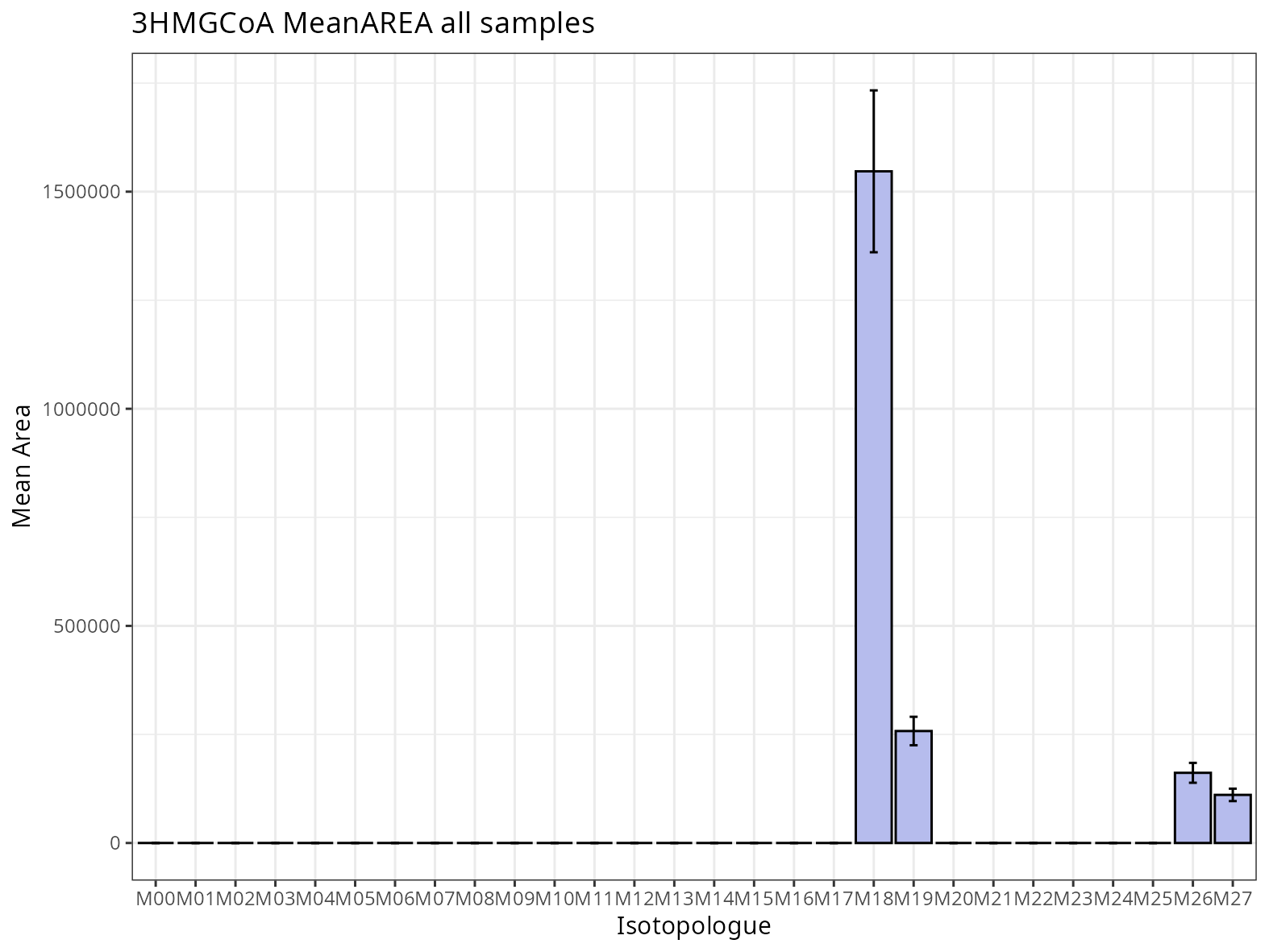

### AREA_NoClass_AcetoAcCoA.png

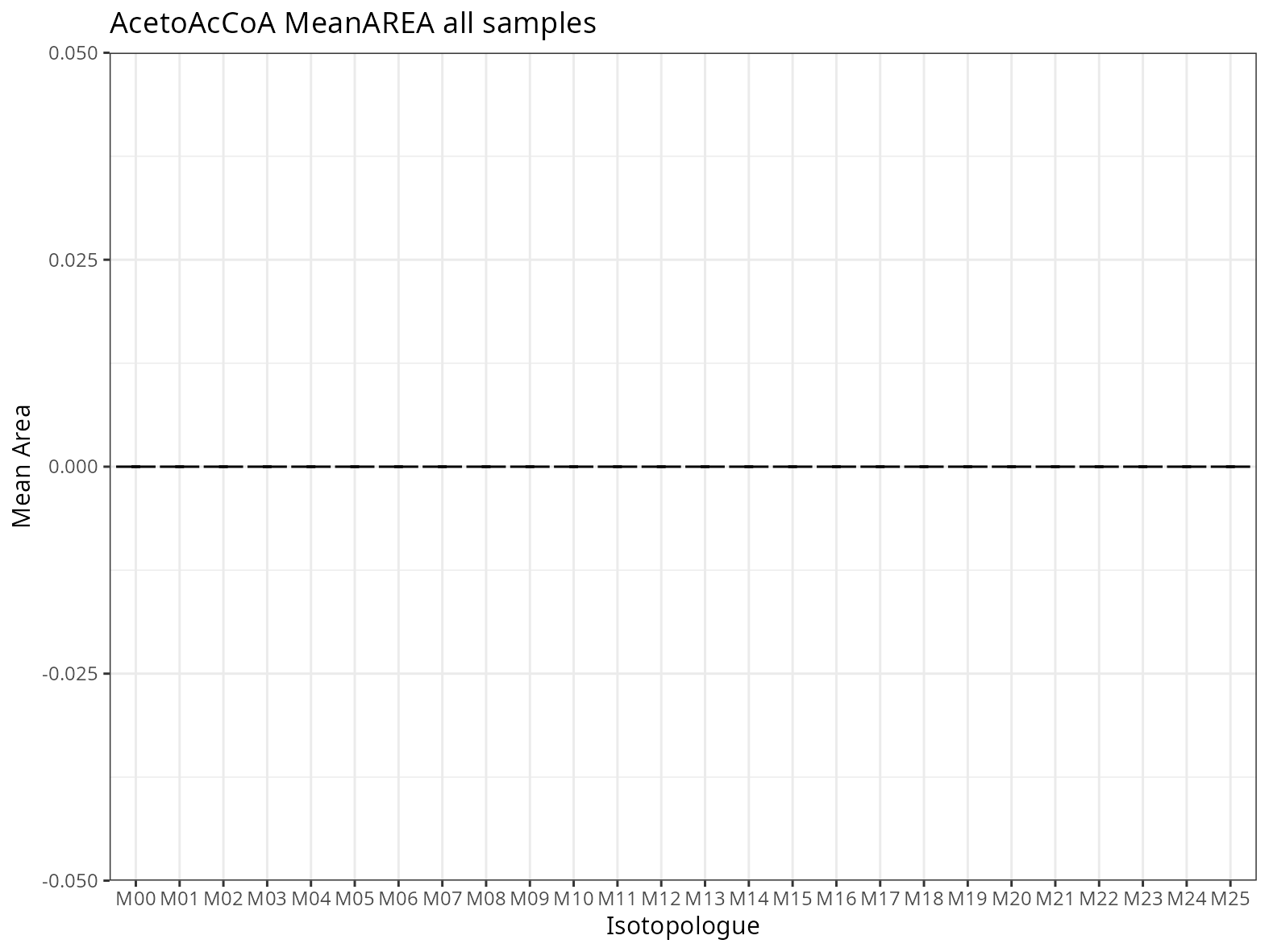

### AREA_NoClass_AcetylCoA.png

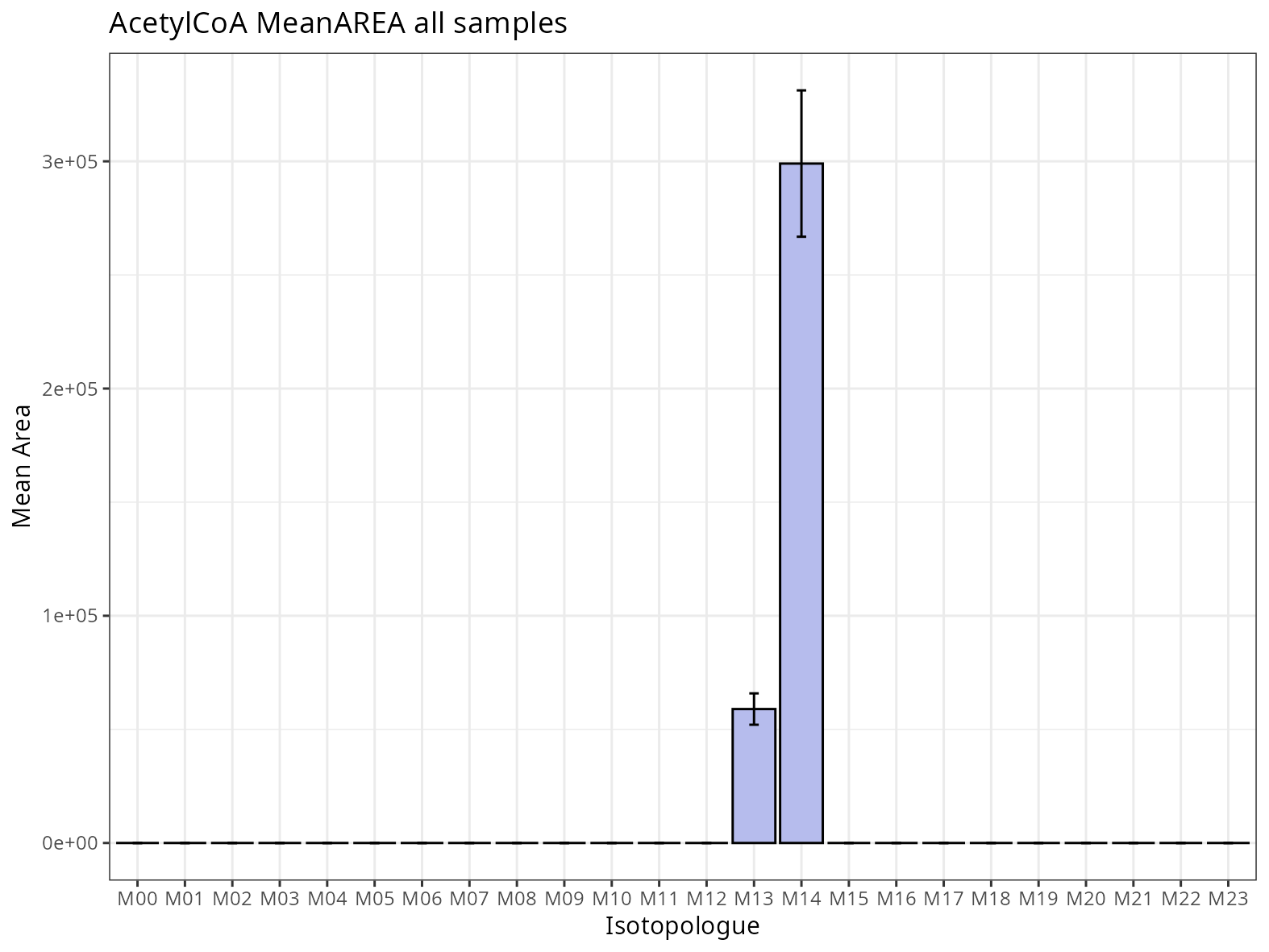

### AREA_NoClass_ButyrylCoA.png

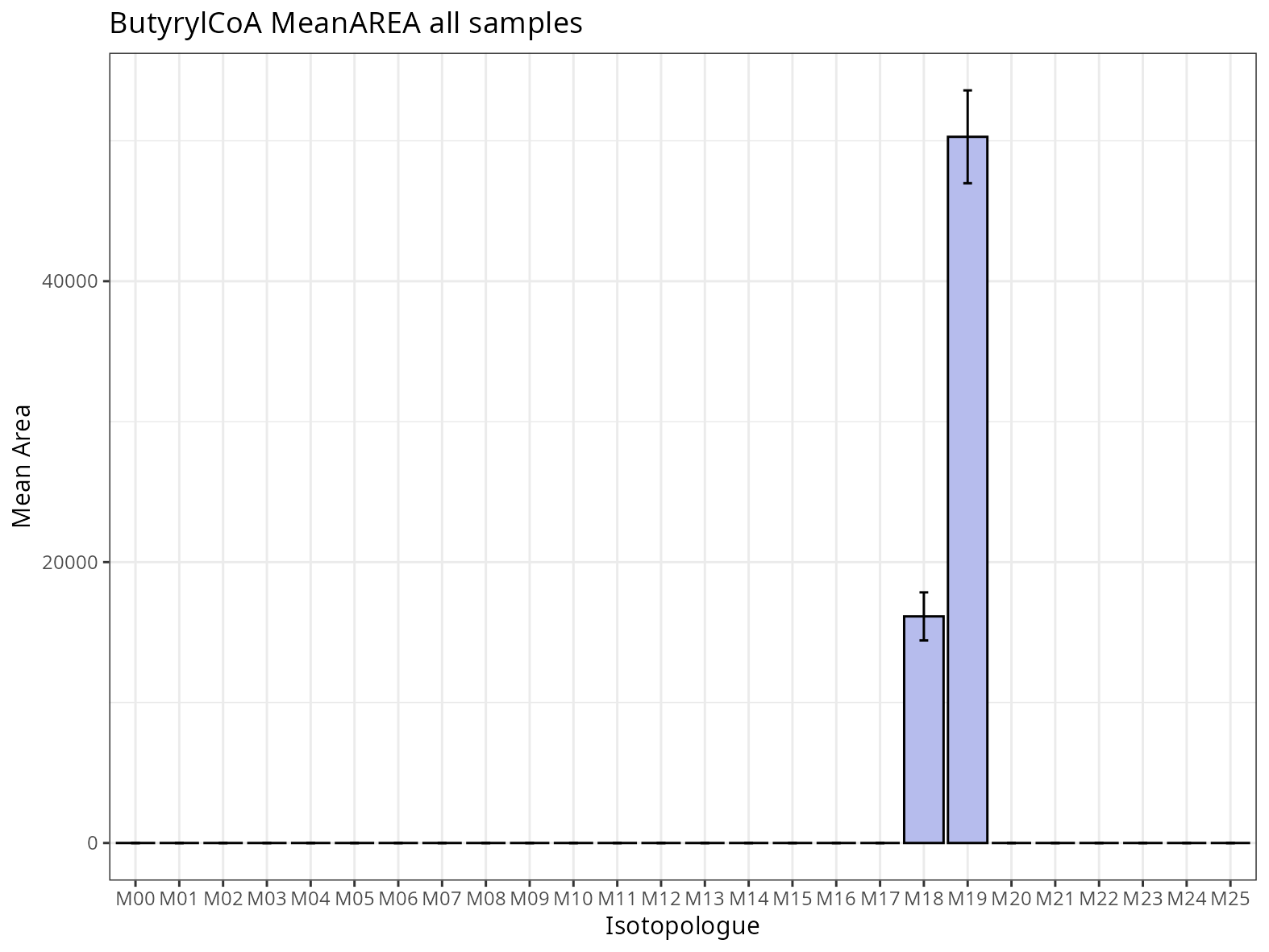

### AREA_NoClass_CoASH.png

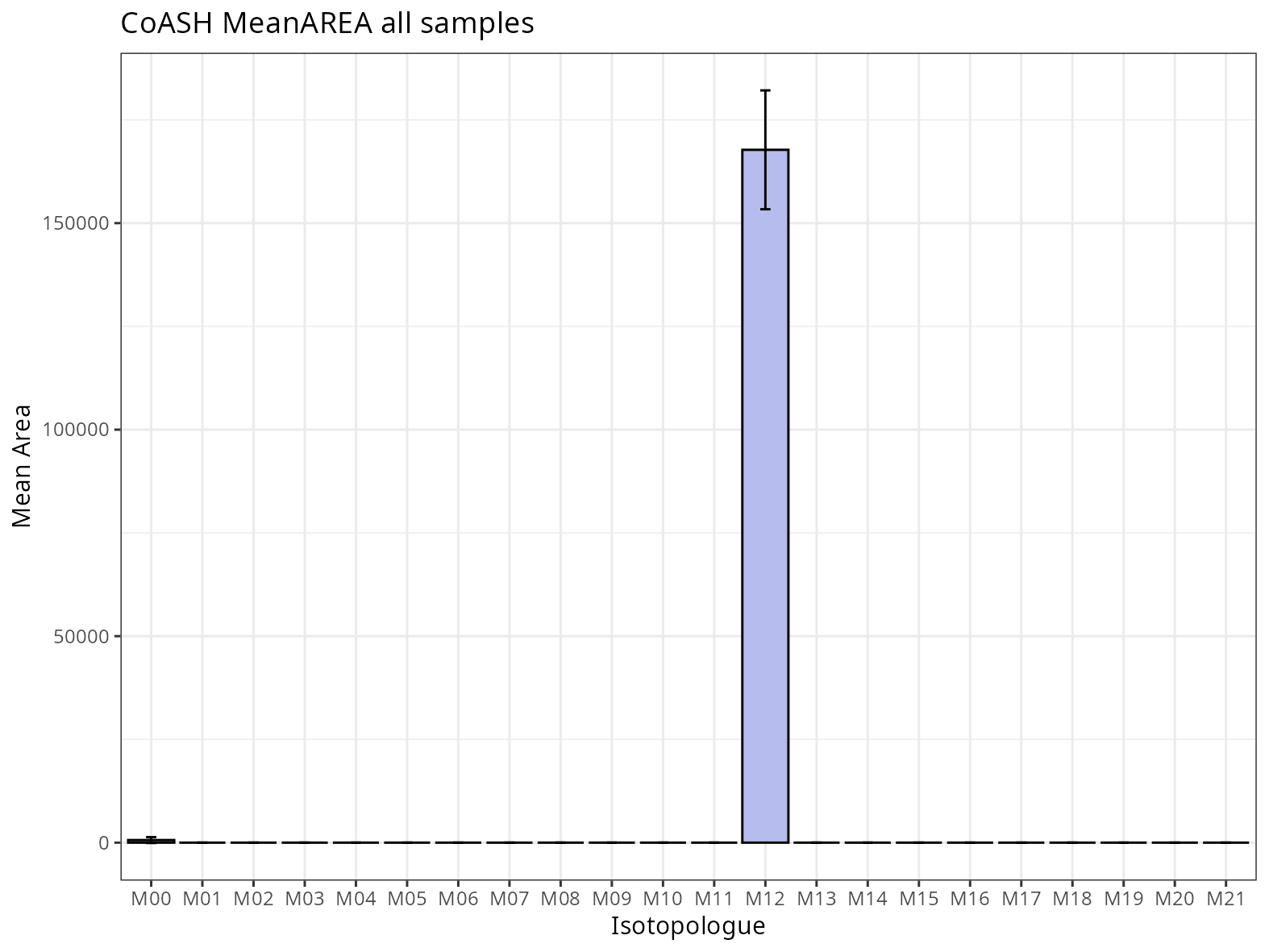

### AREA_NoClass_CrotonylCoA.png

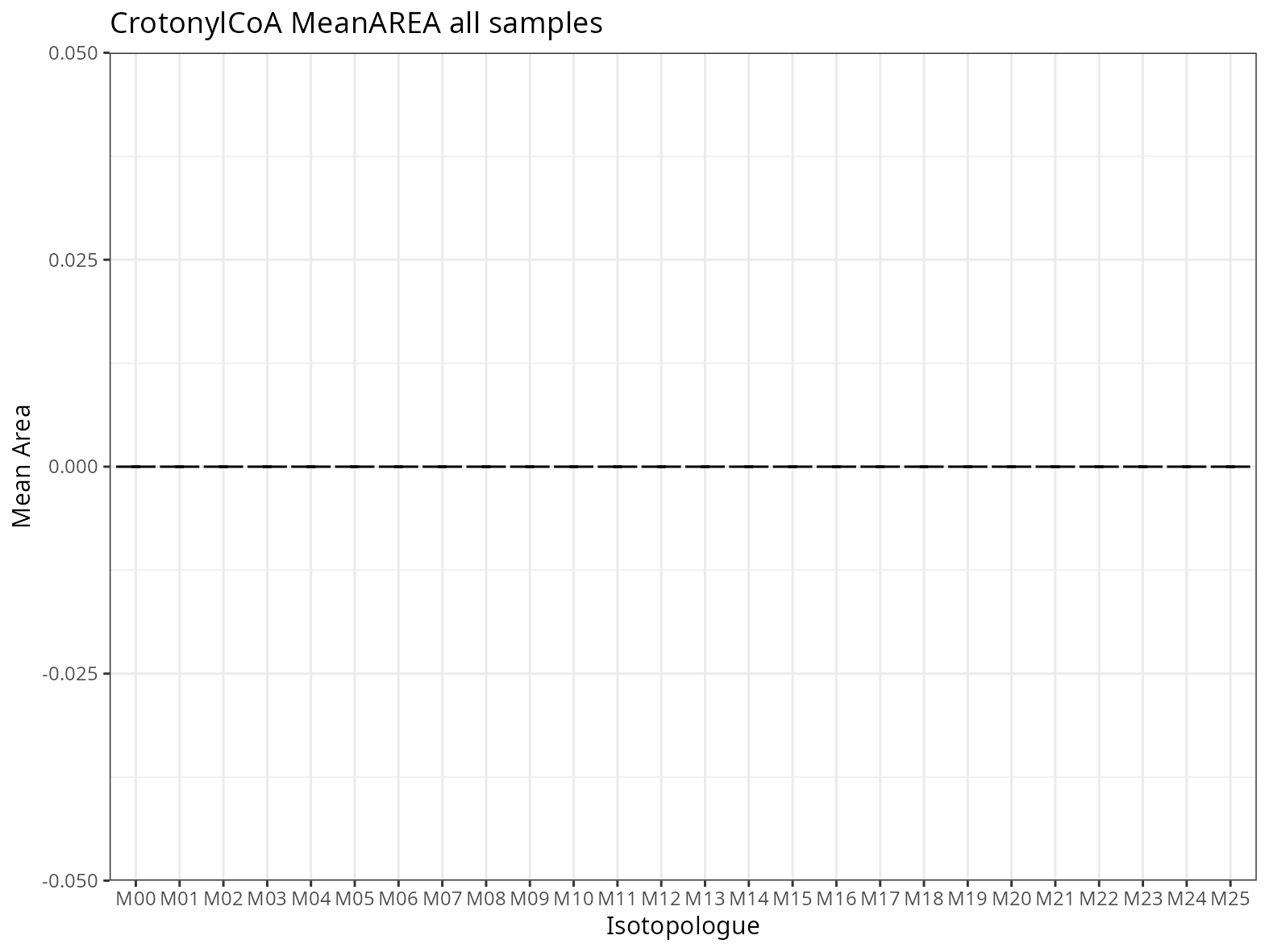

### AREA_NoClass_HexanoylCoA.png

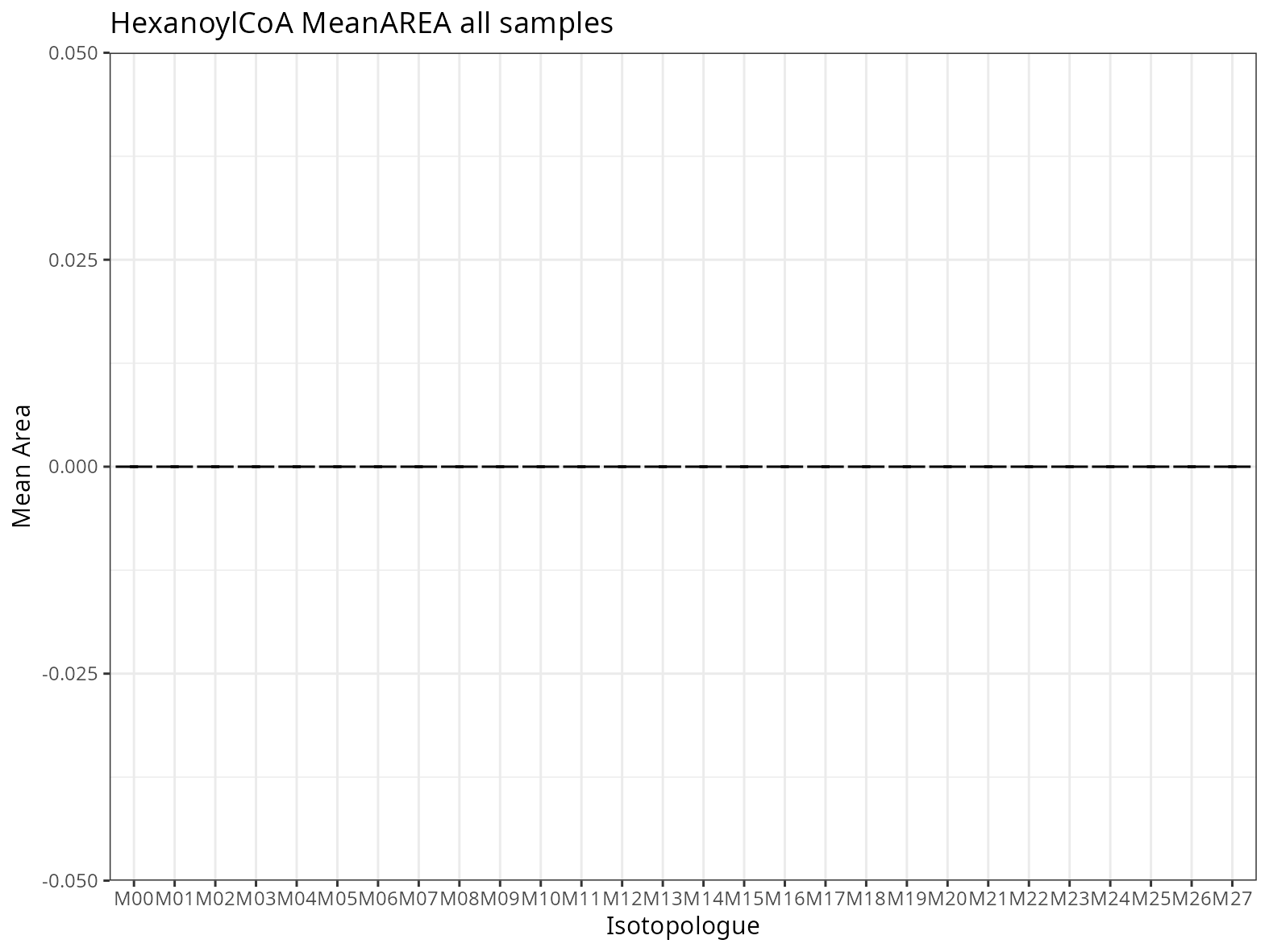

### AREA_NoClass_MalonylCoA.png

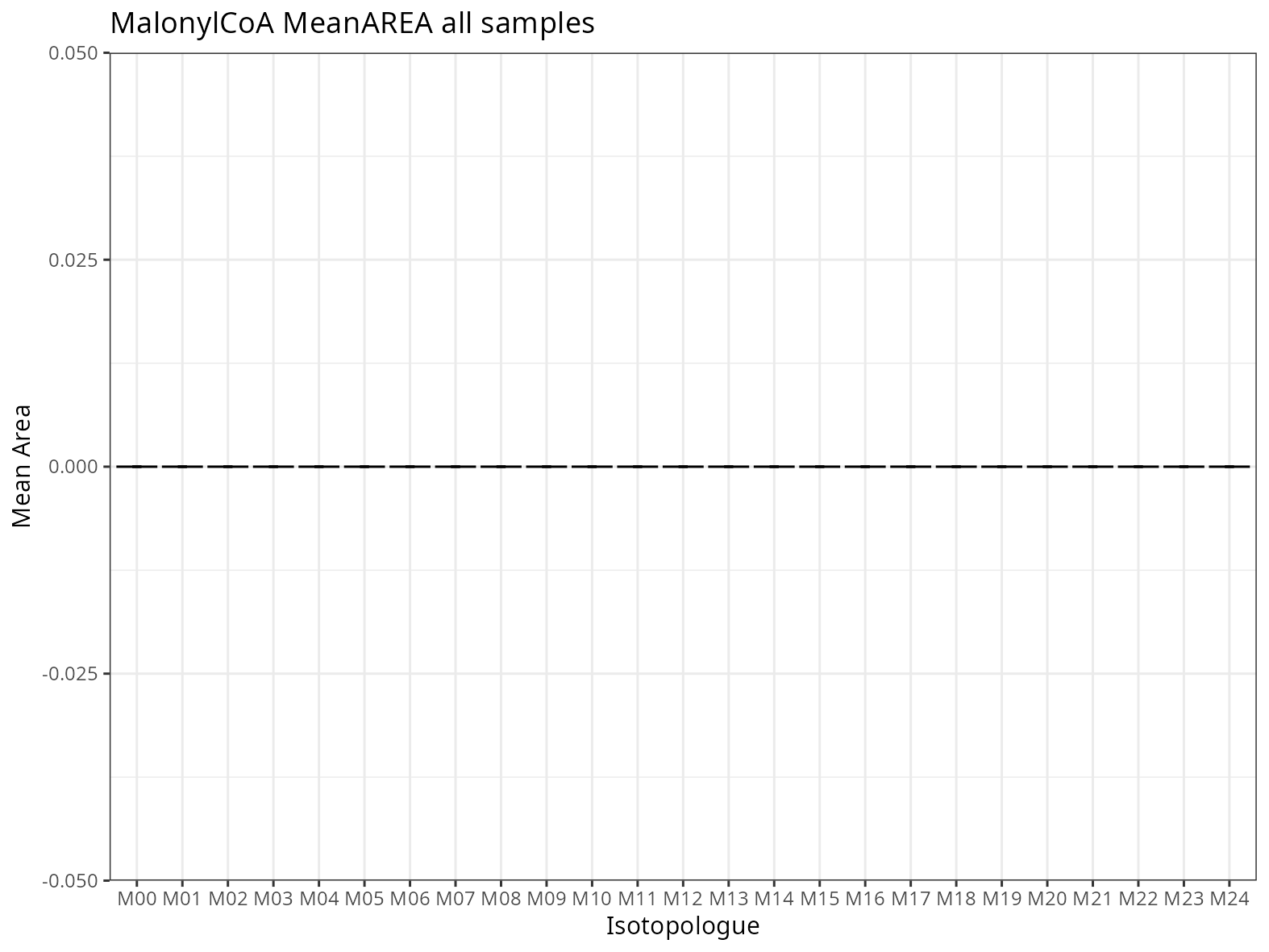

### AREA_NoClass_mMalonylCoA.png

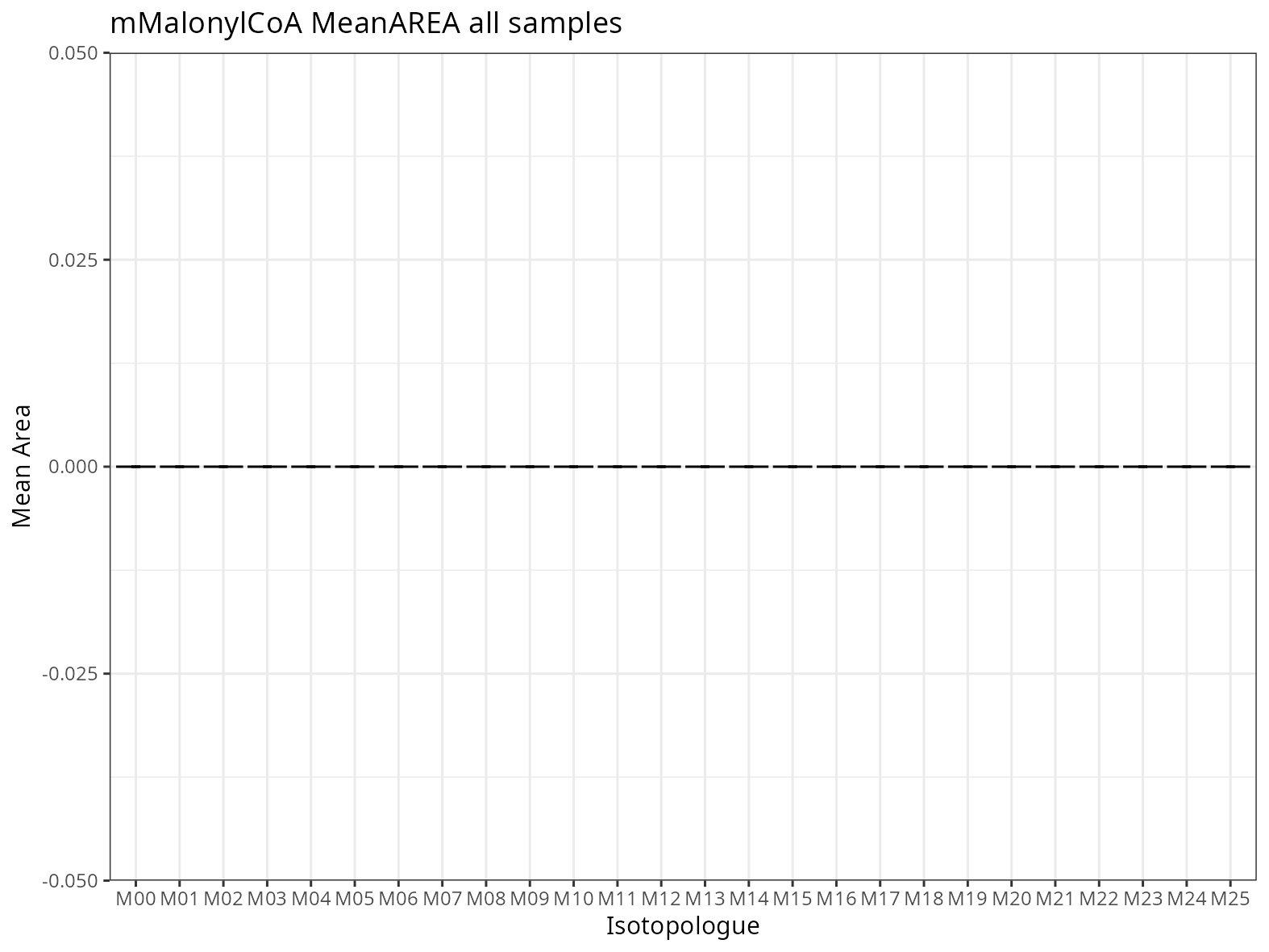

### AREA_NoClass_OctanoylCoA.png

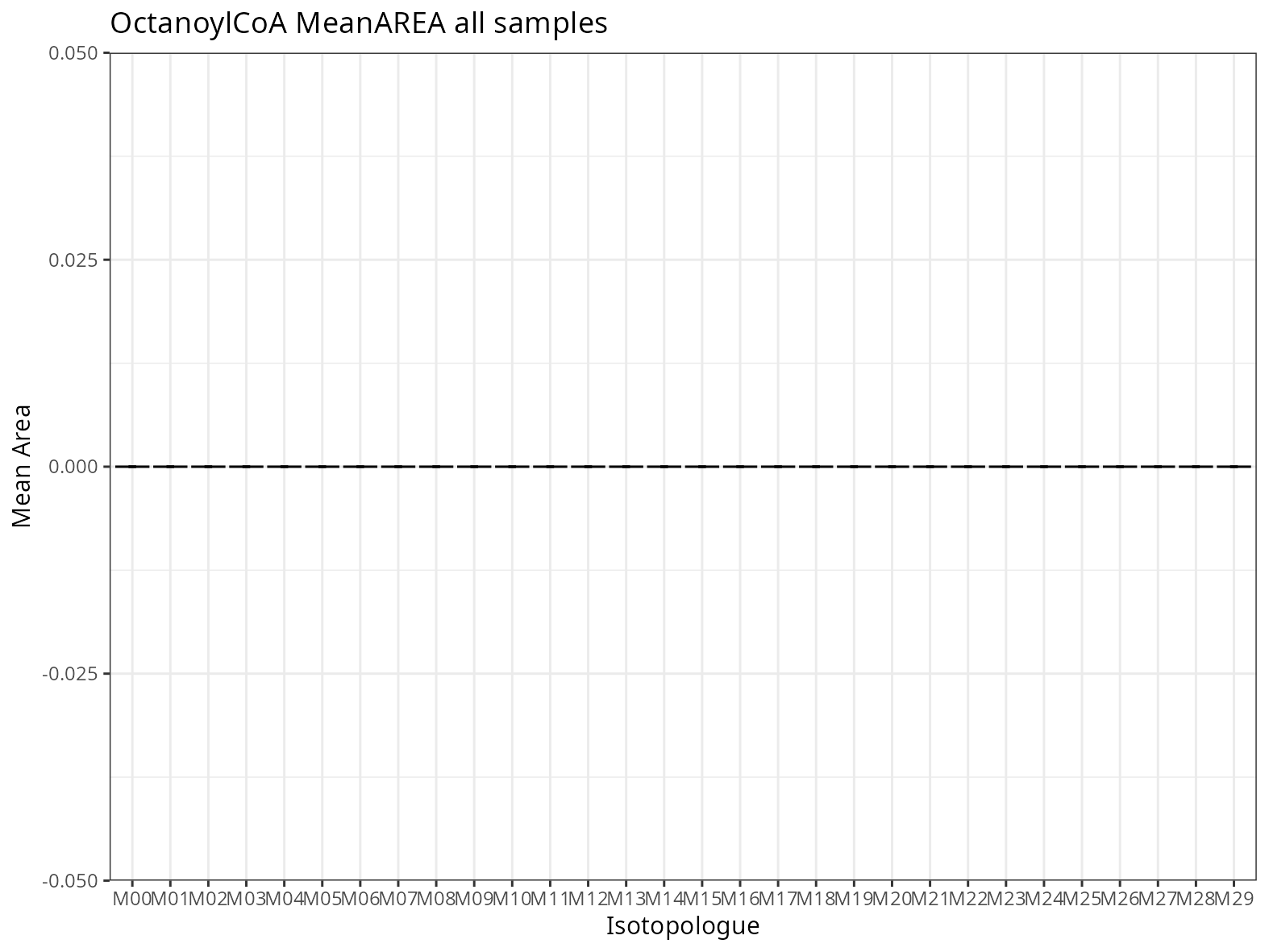

### AREA_NoClass_OHButyrylCoA.png

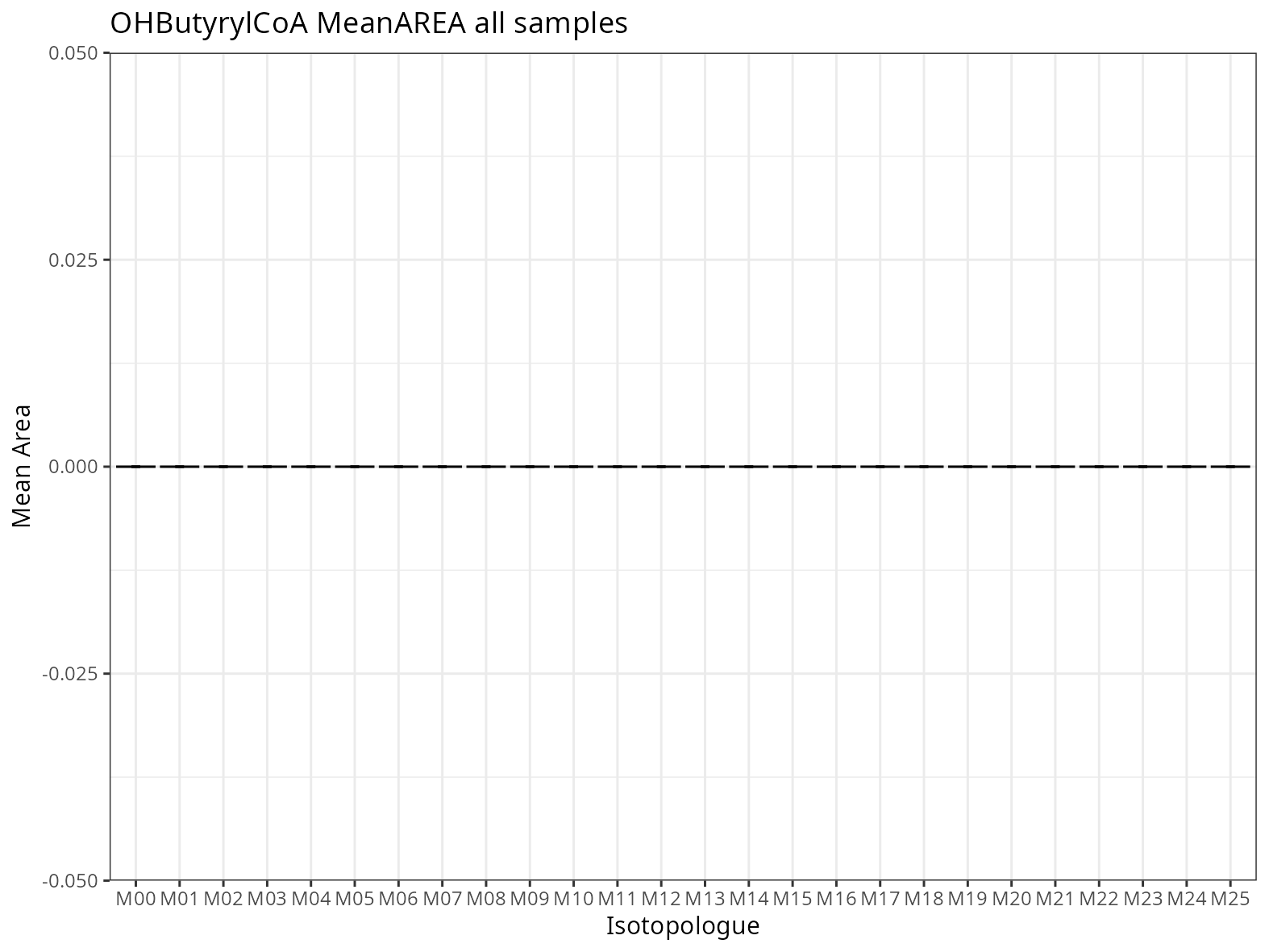

### AREA_NoClass_OHPropCoA.png

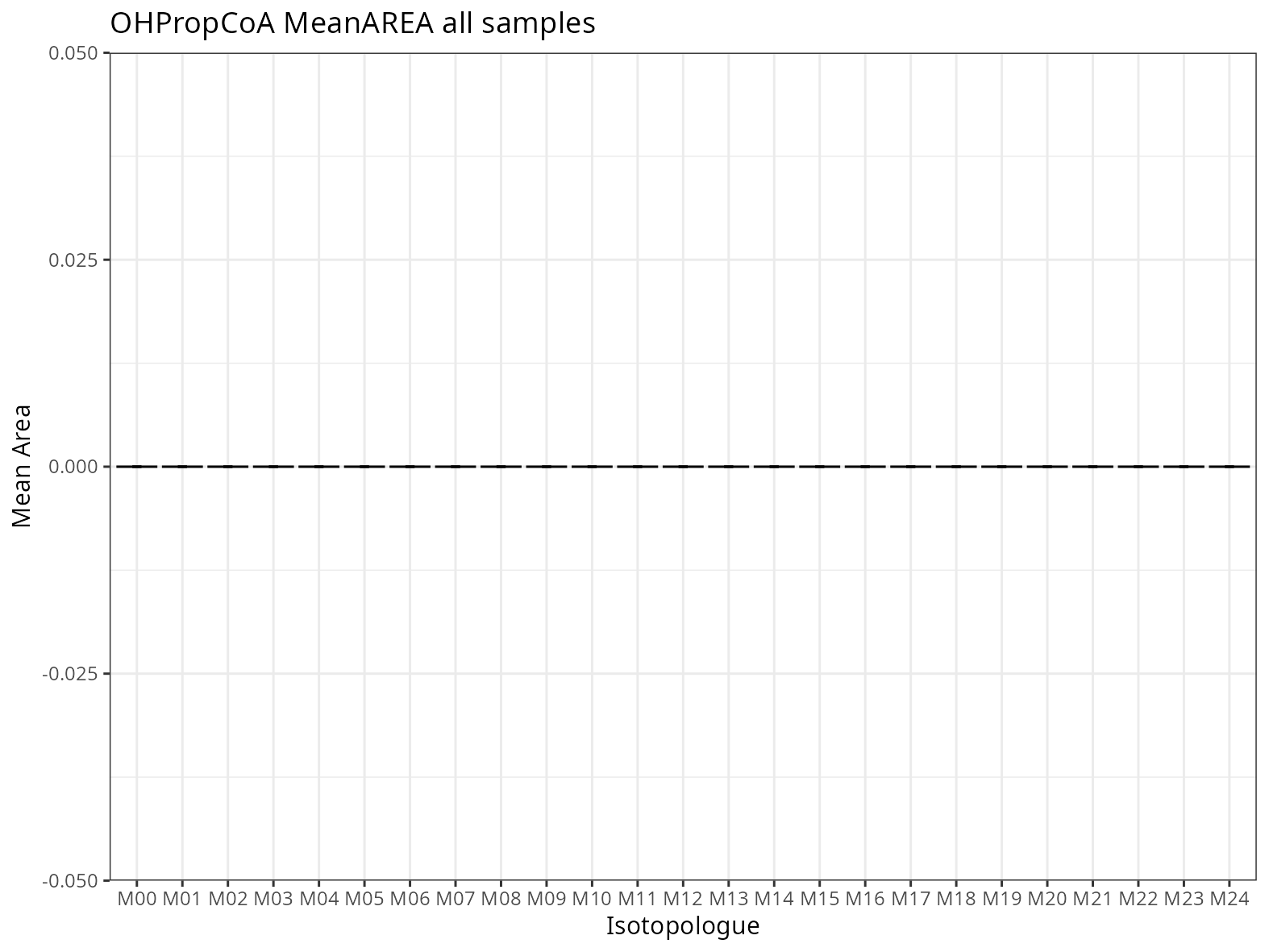

### AREA_NoClass_PropCoA.png

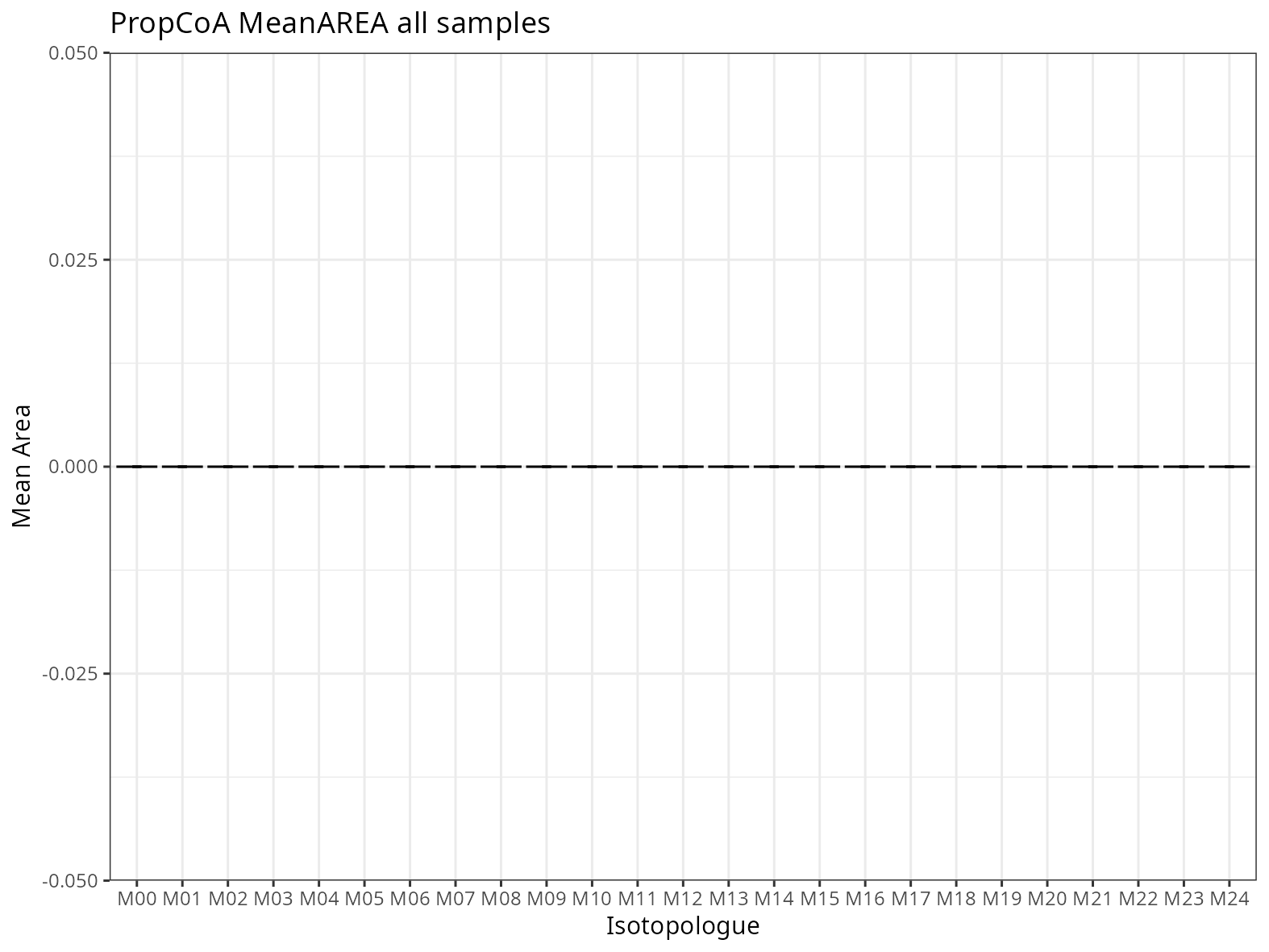

### AREA_NoClass_SuccinylCoA.png

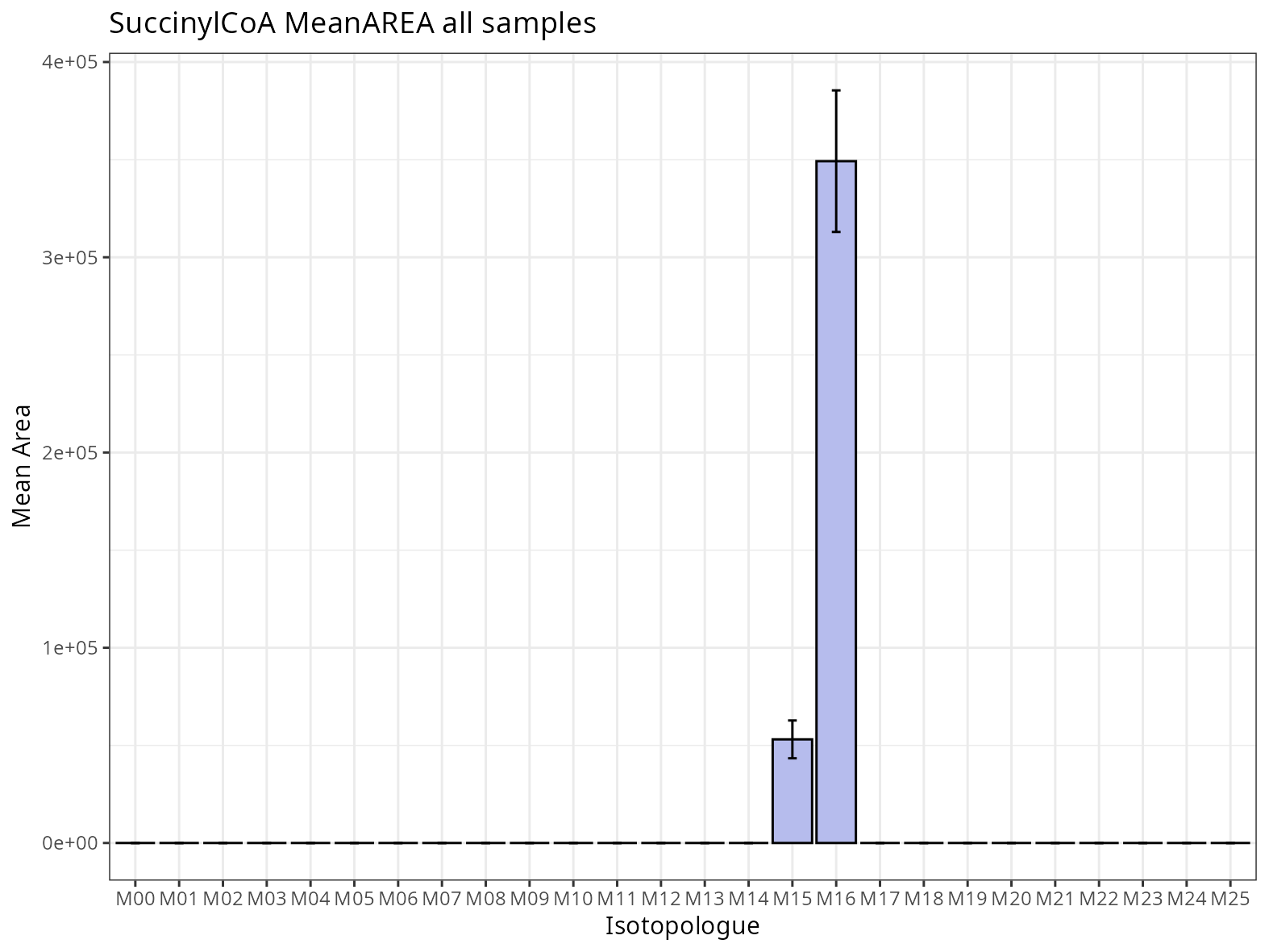

### AREA_Polyamines_Cadaverine.png

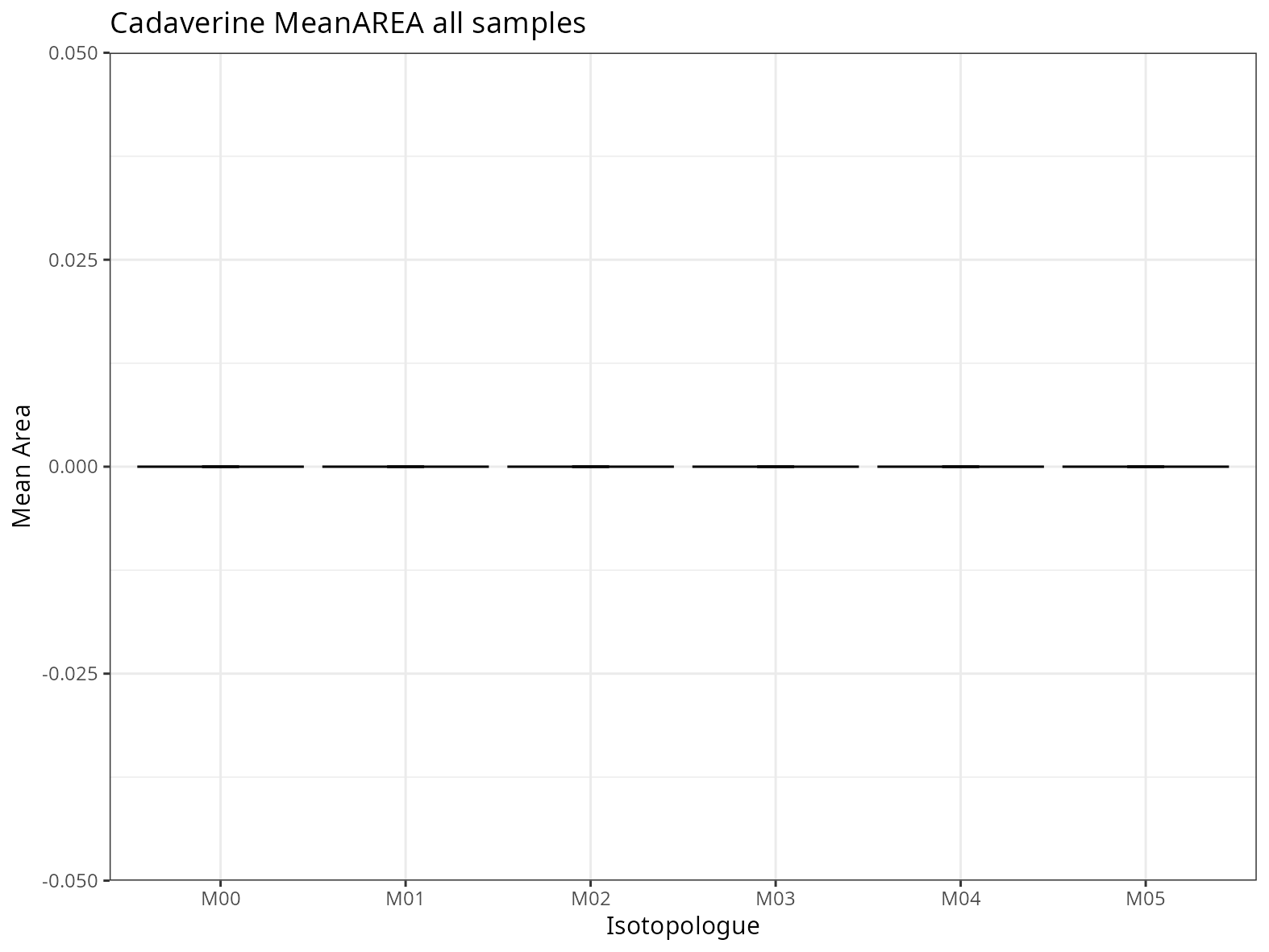

### AREA_Polyamines_Putrescine.png

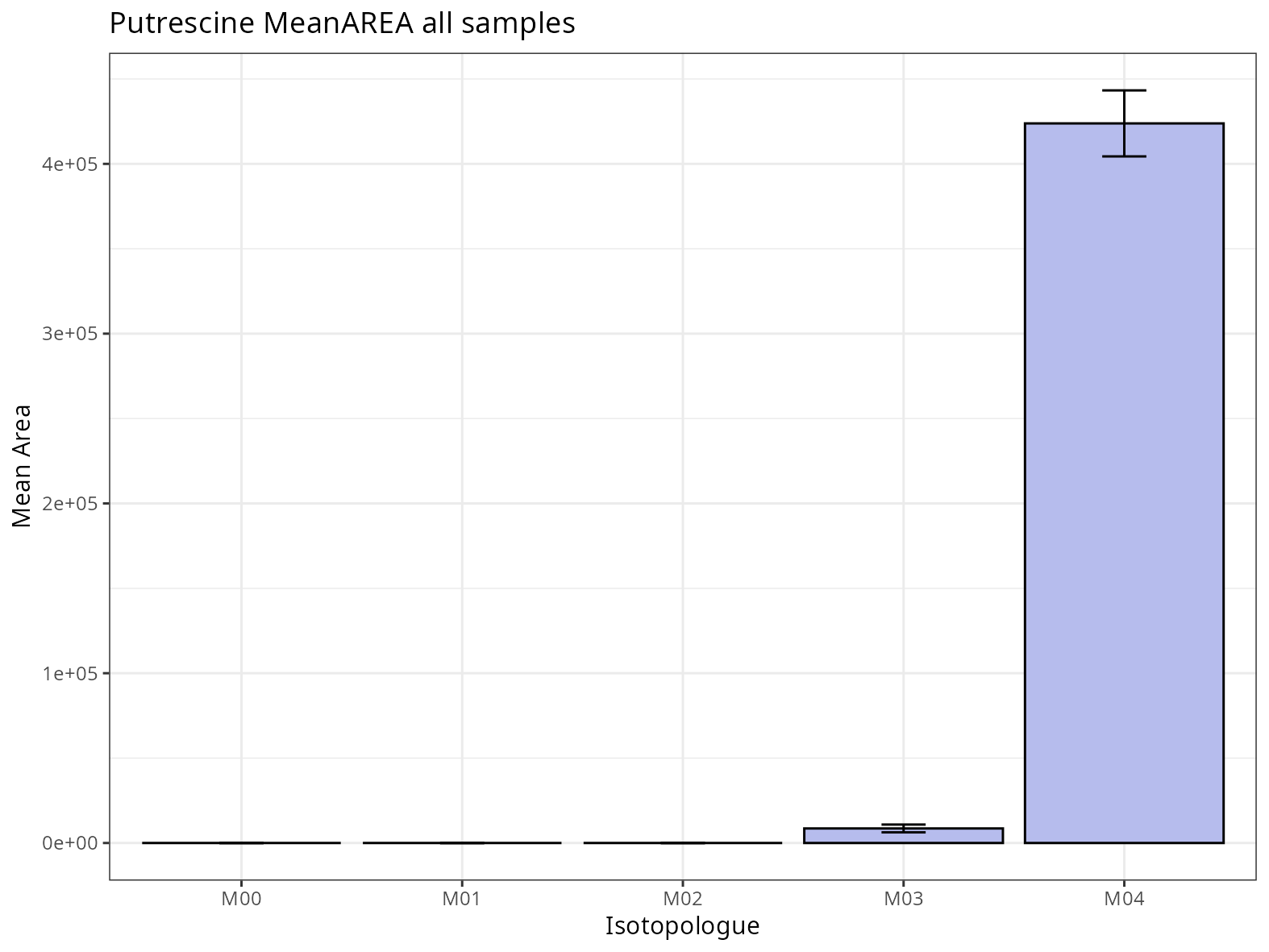

### AREA_Polyamines_Spermidine.png

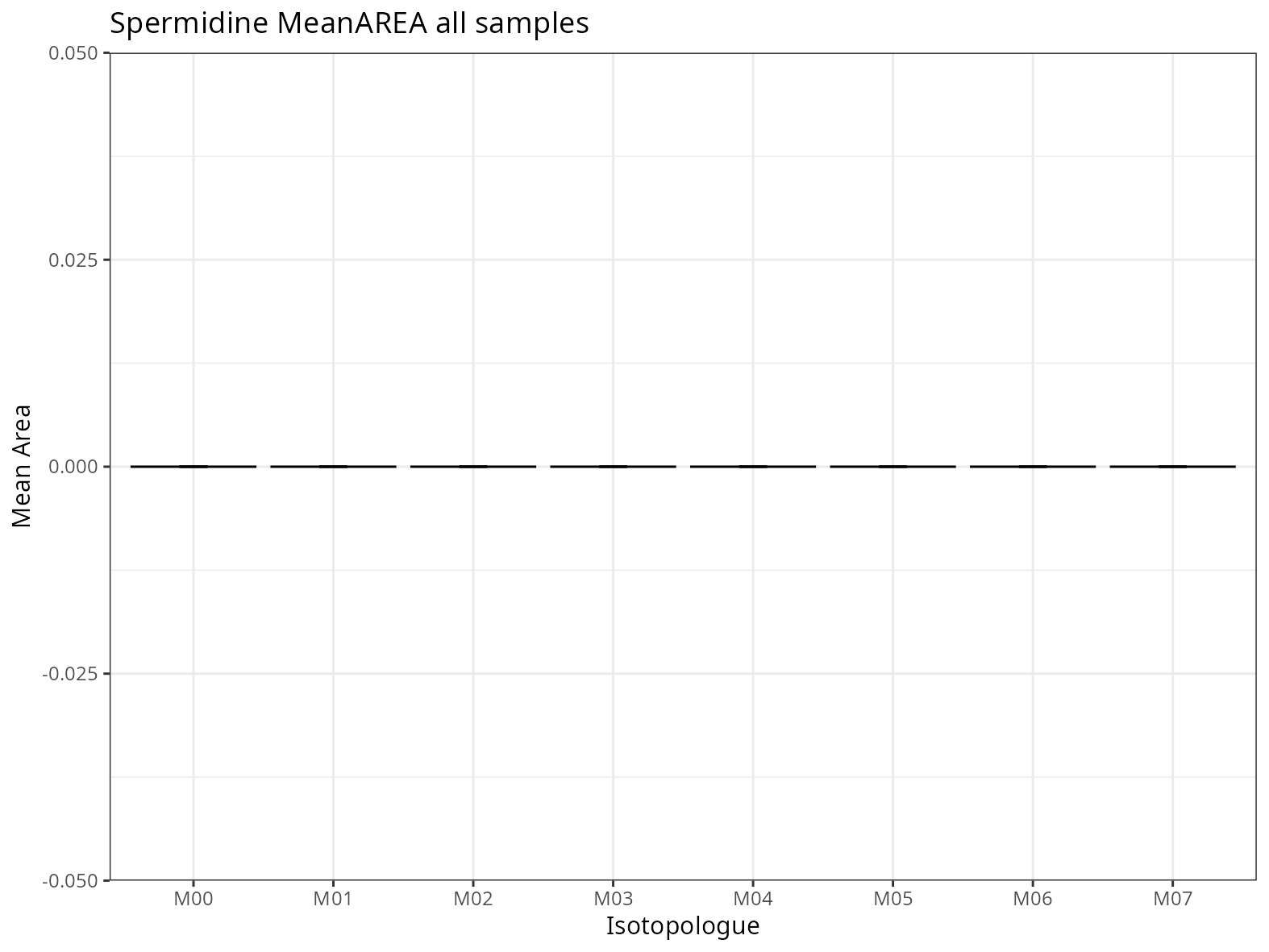

### AREA_Polyamines_Spermine.png

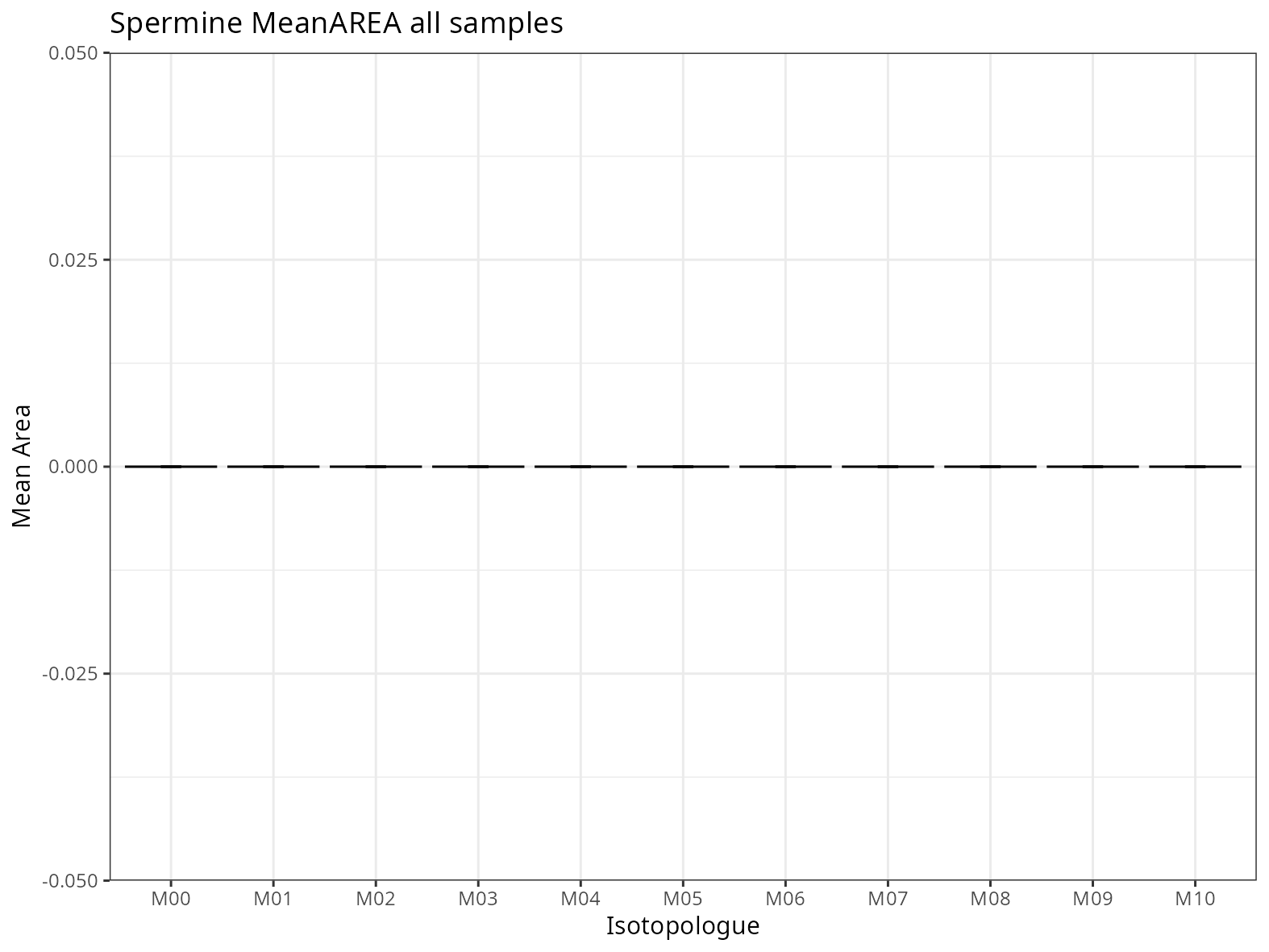

### barplot_Area.png

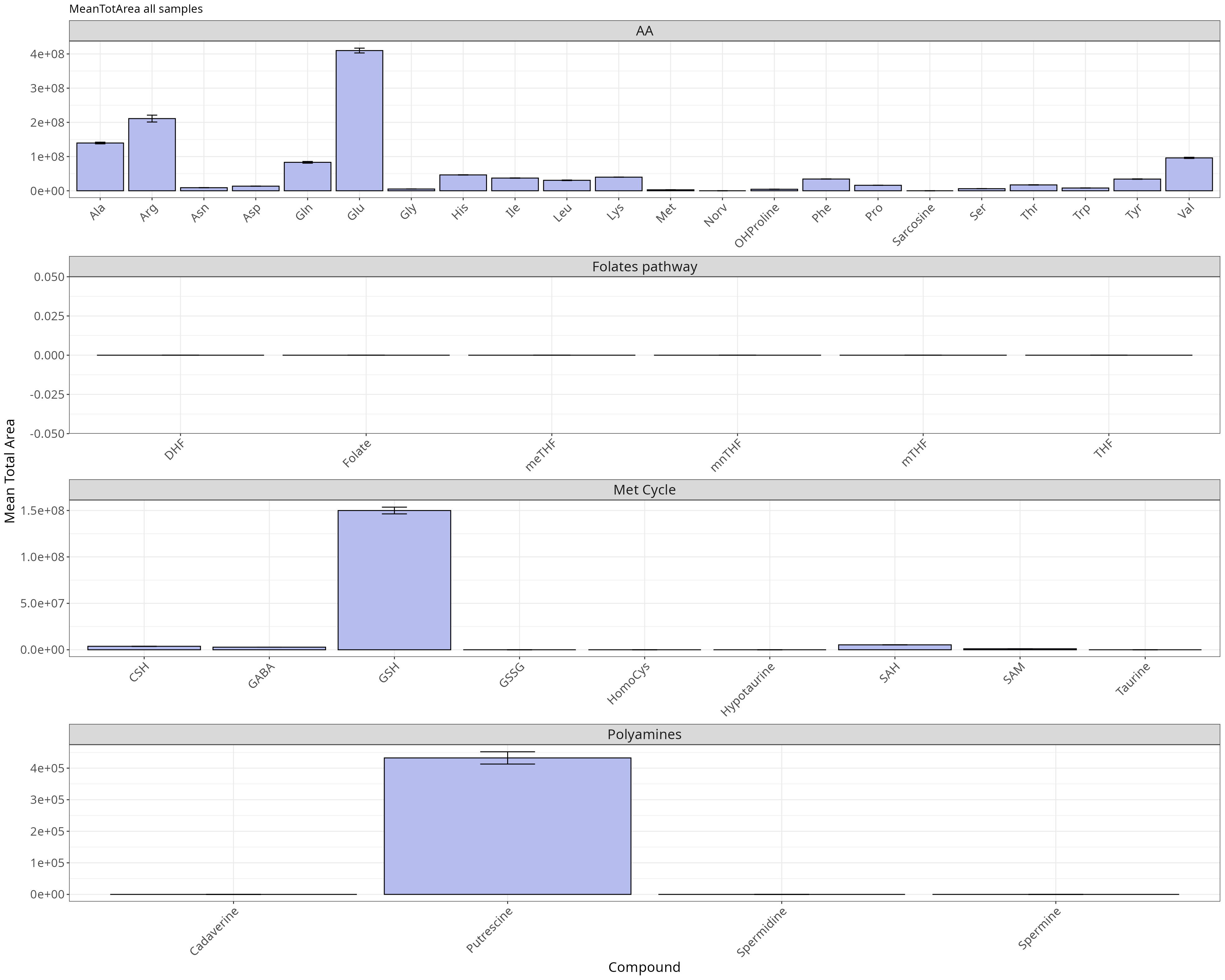

### barplot_Area.png

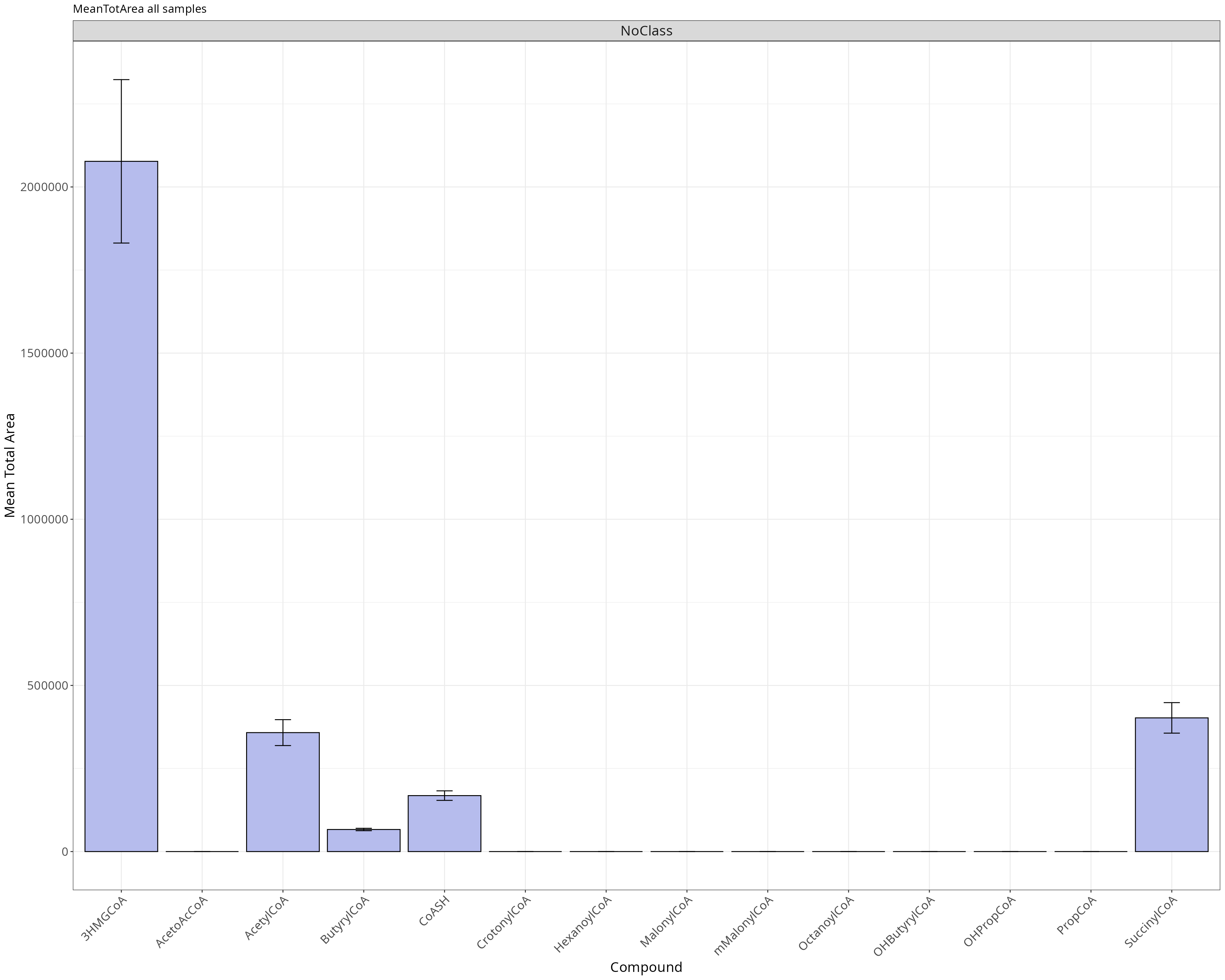

### barplot_Area.png

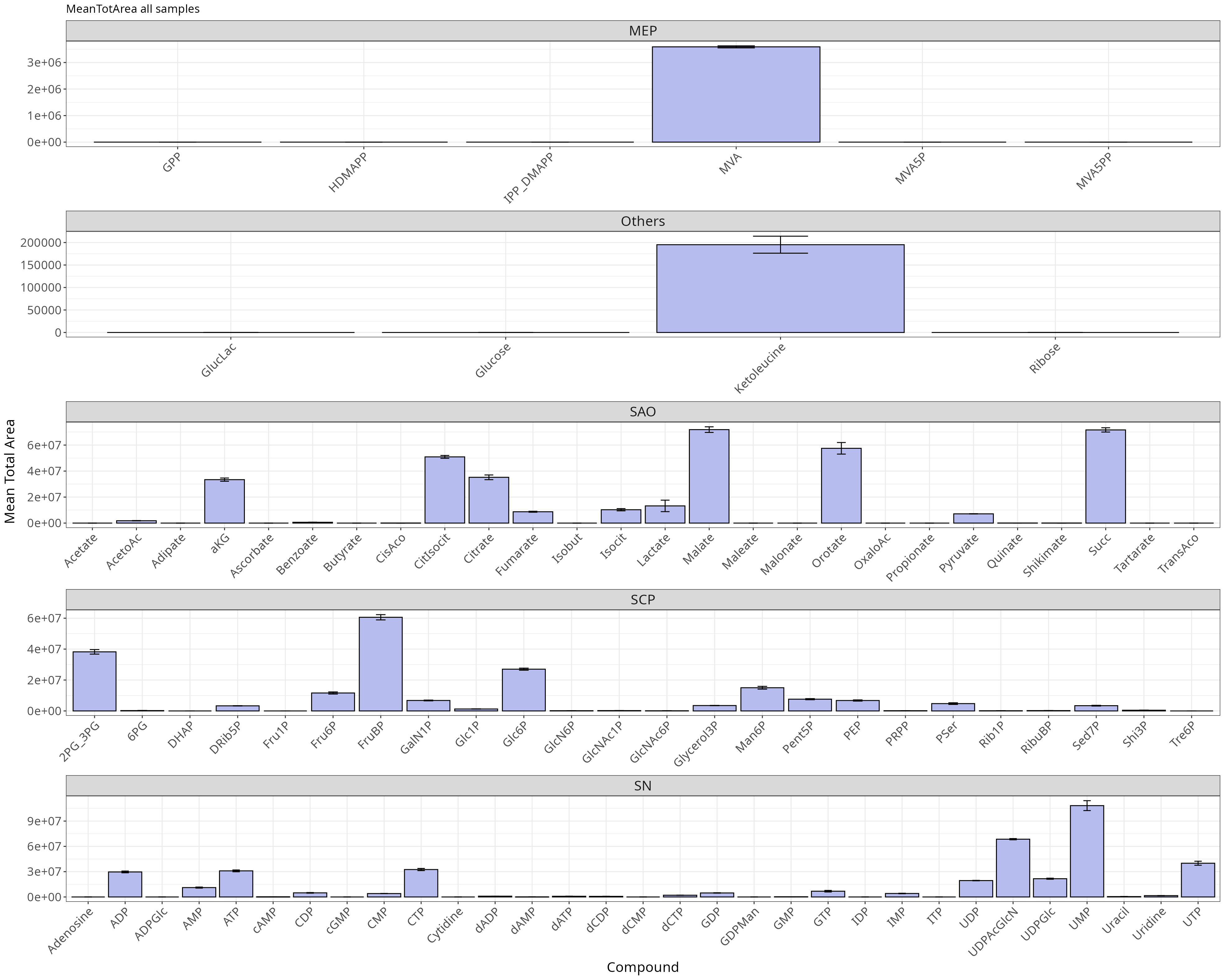

### barplot_EnrC13.png

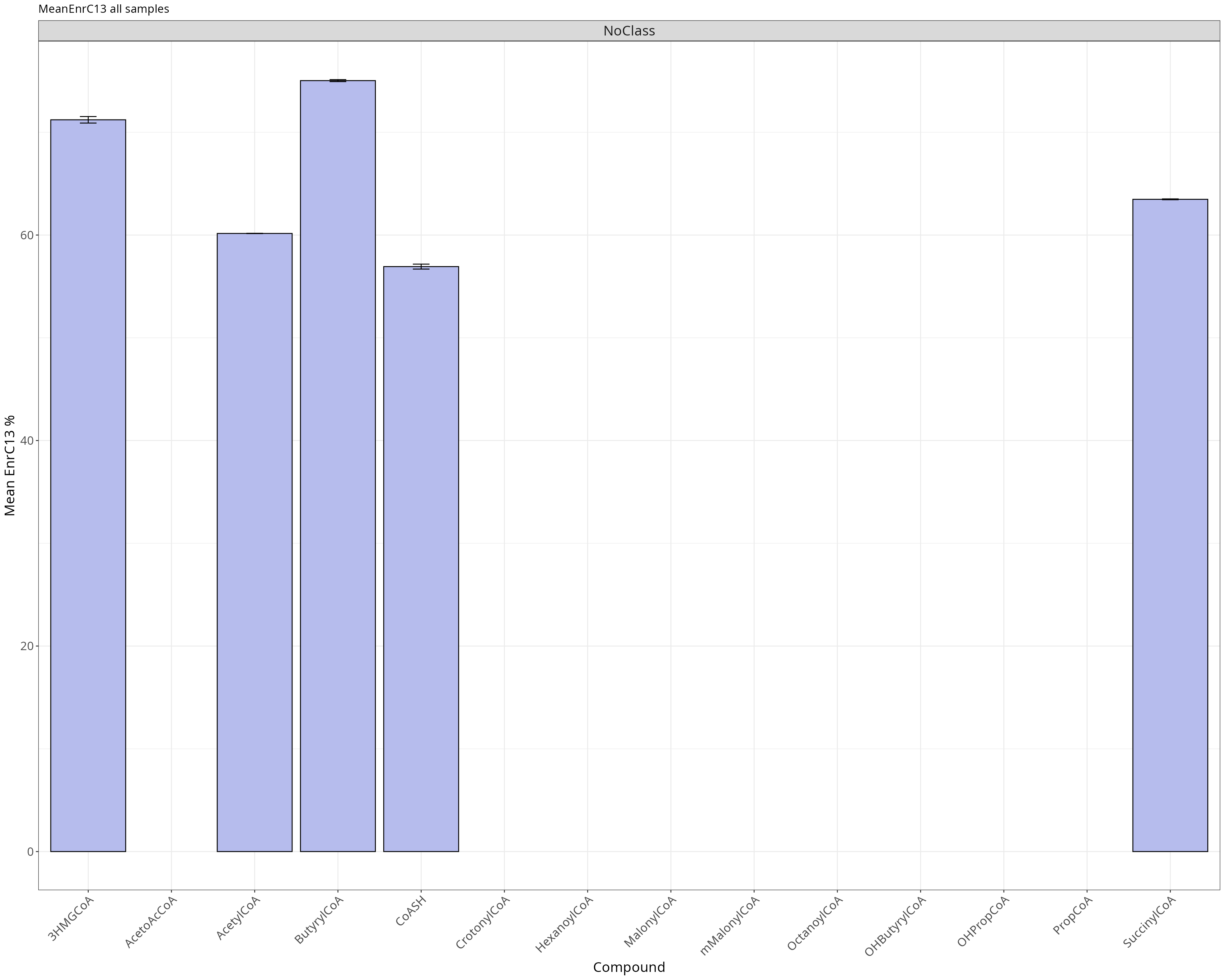

### barplot_EnrC13.png

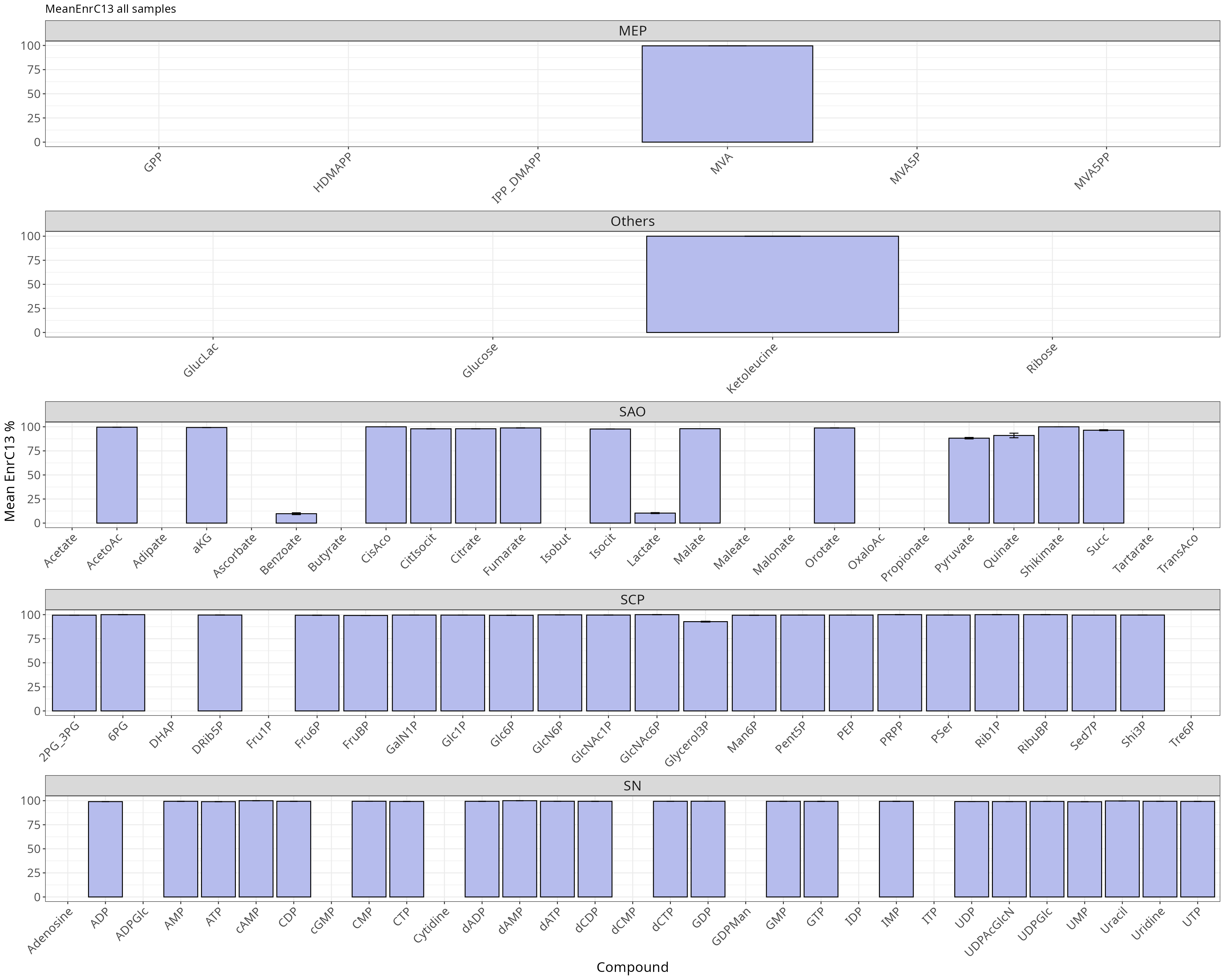

### CID_AA_Ala.png

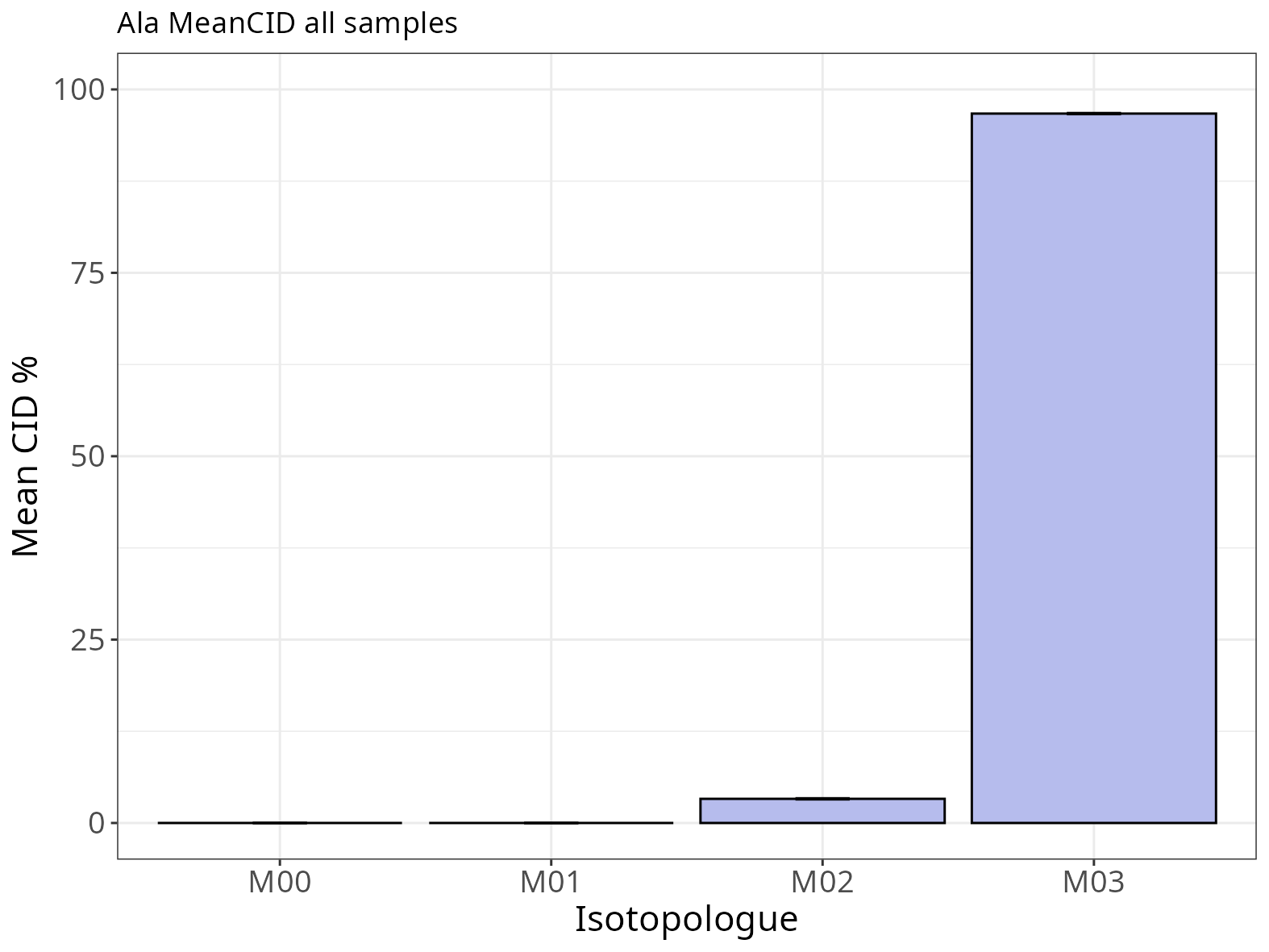

### CID_AA_Glu.png

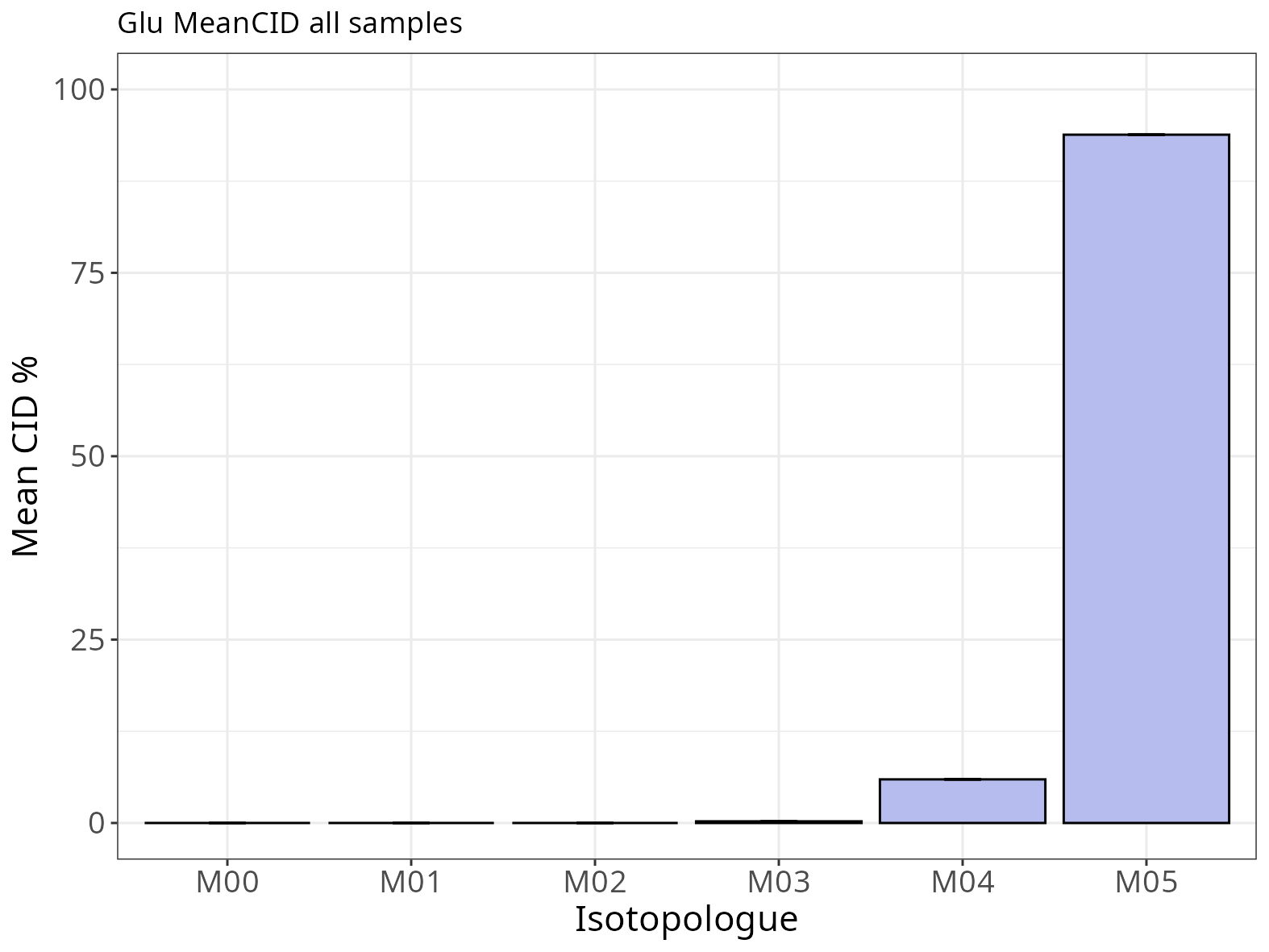

### CID_AA_Ile.png

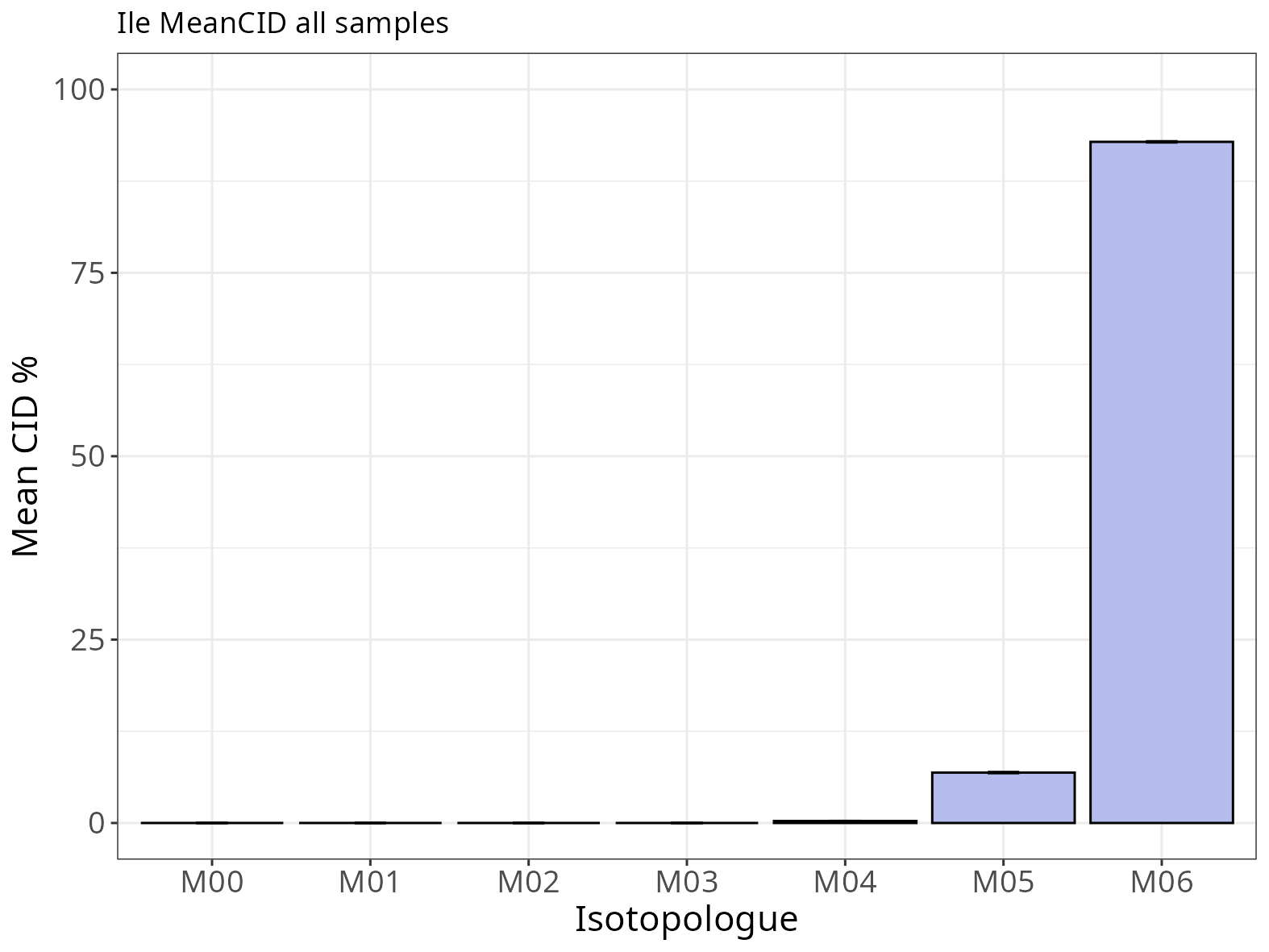

### CID_AA_Tyr.png

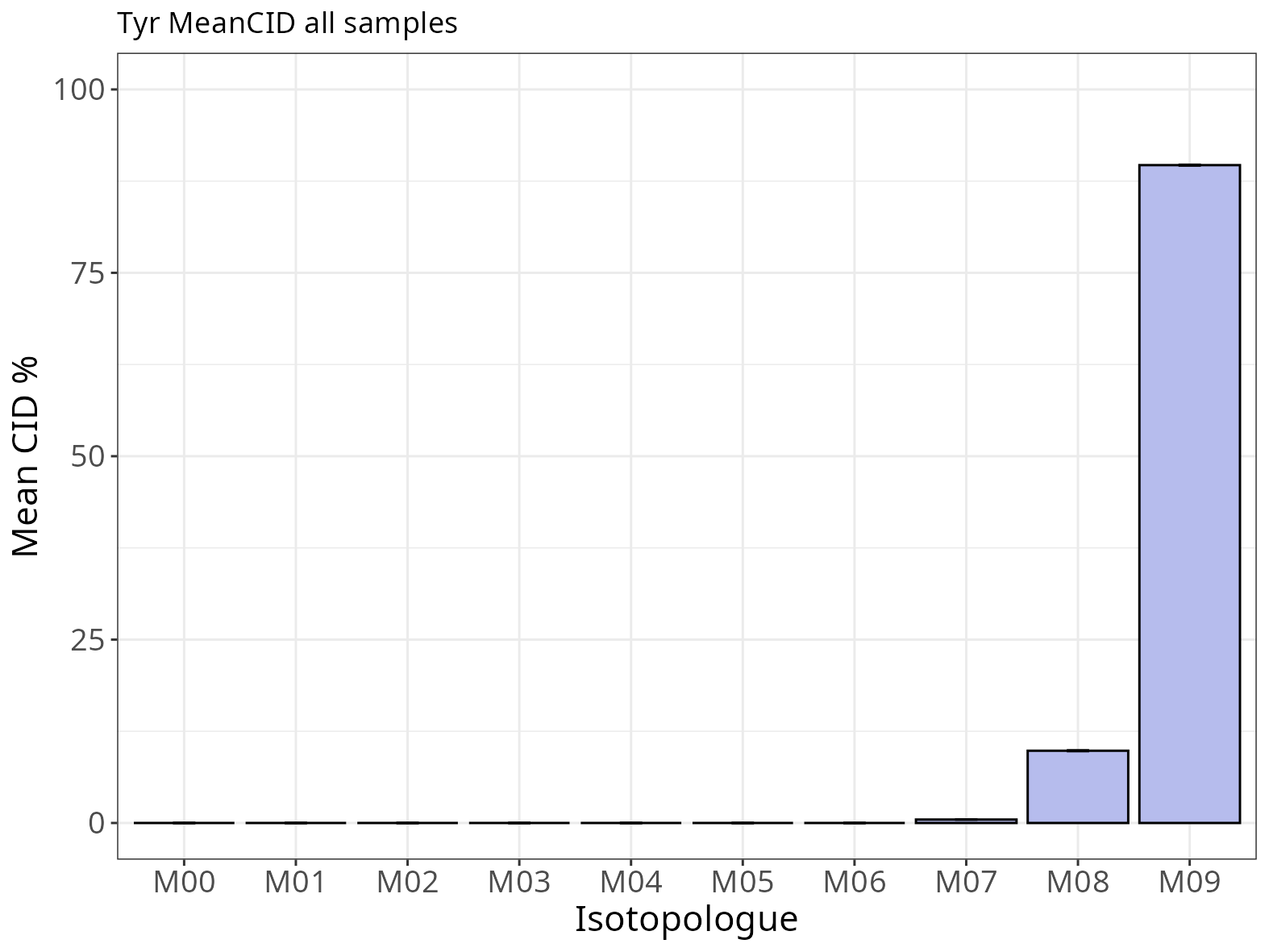

### CID_Folates pathway_mTHF.png

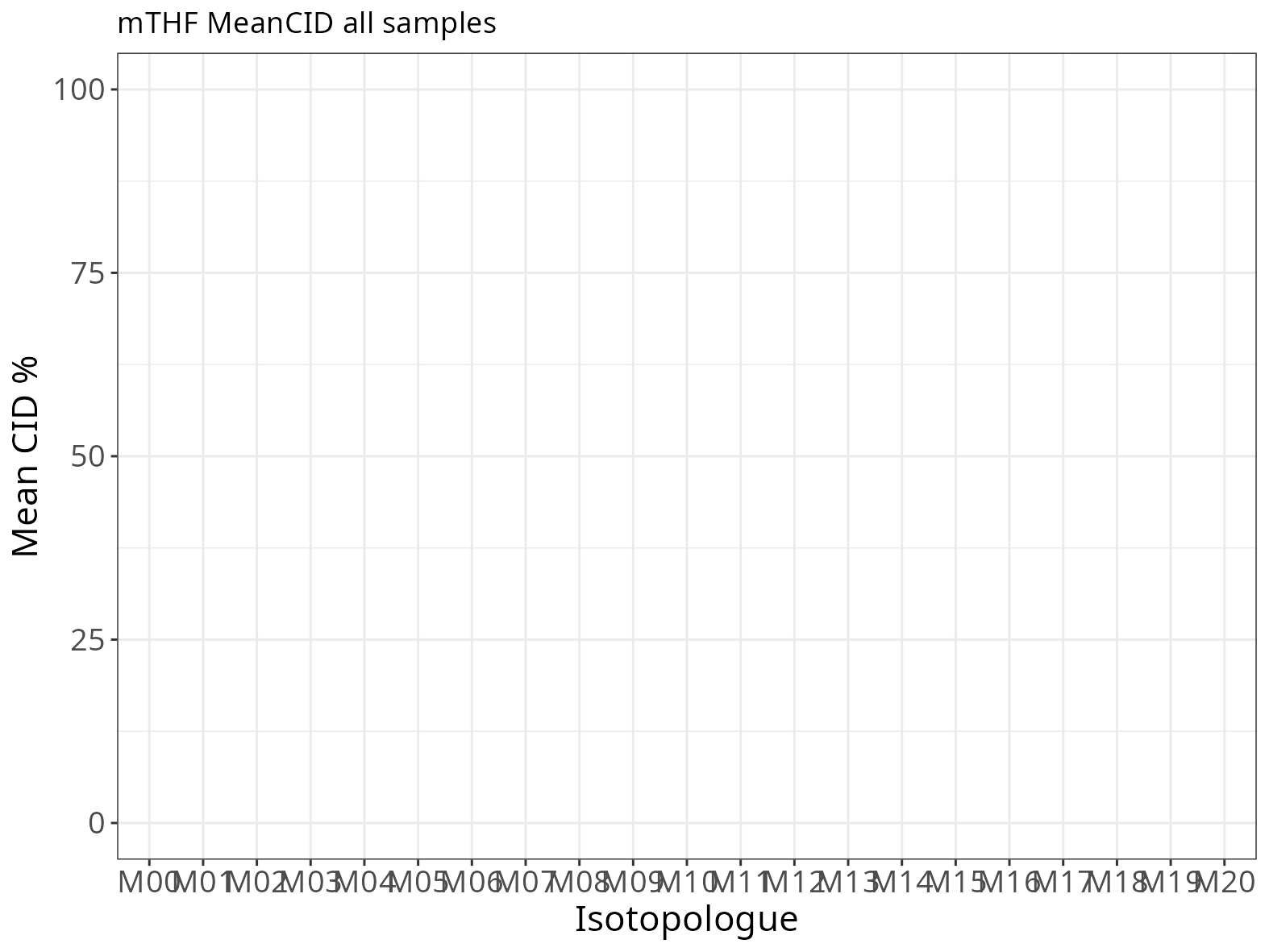

### CID_MEP_MVA.png

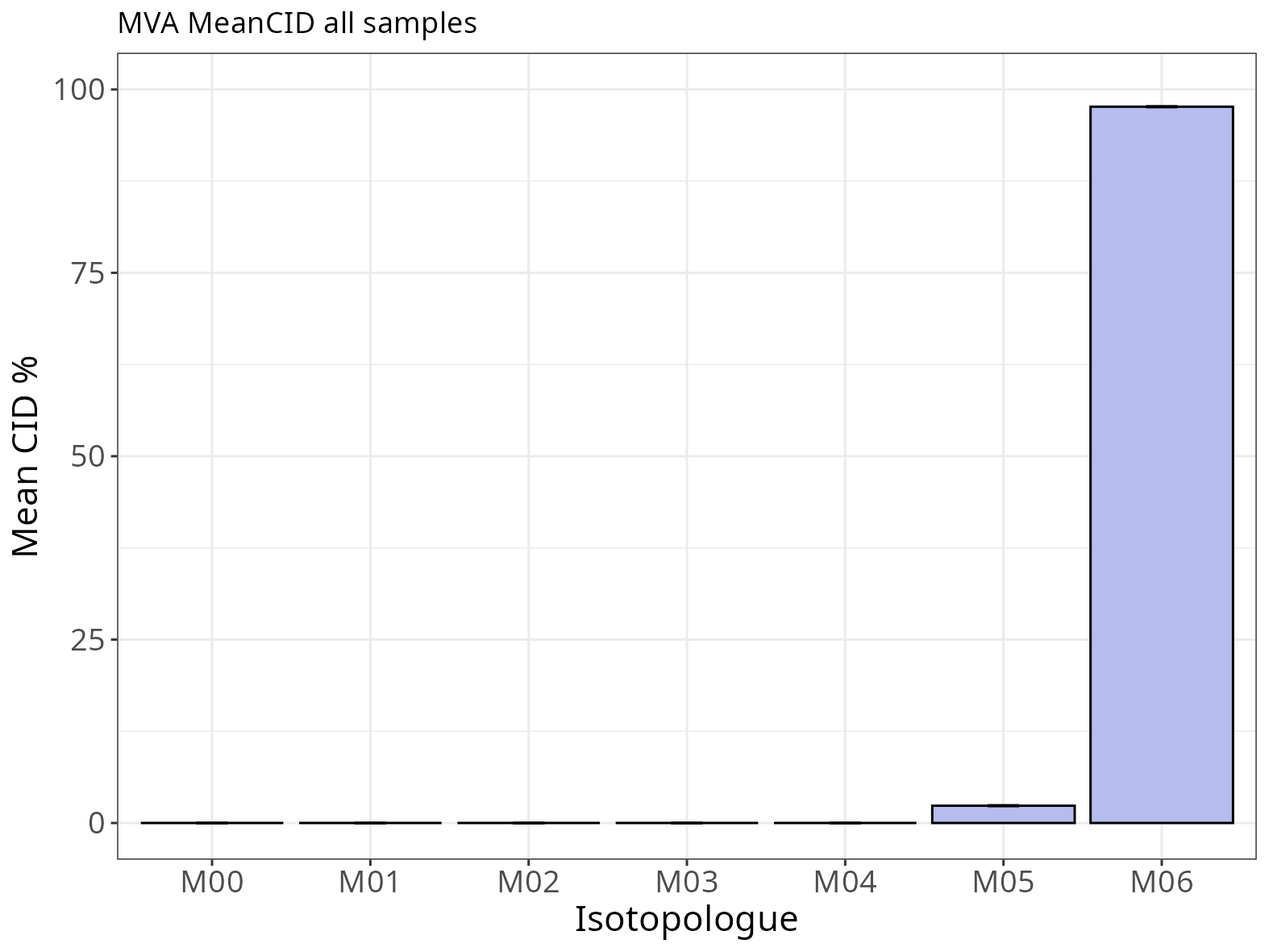

### CID_Met Cycle_GABA.png

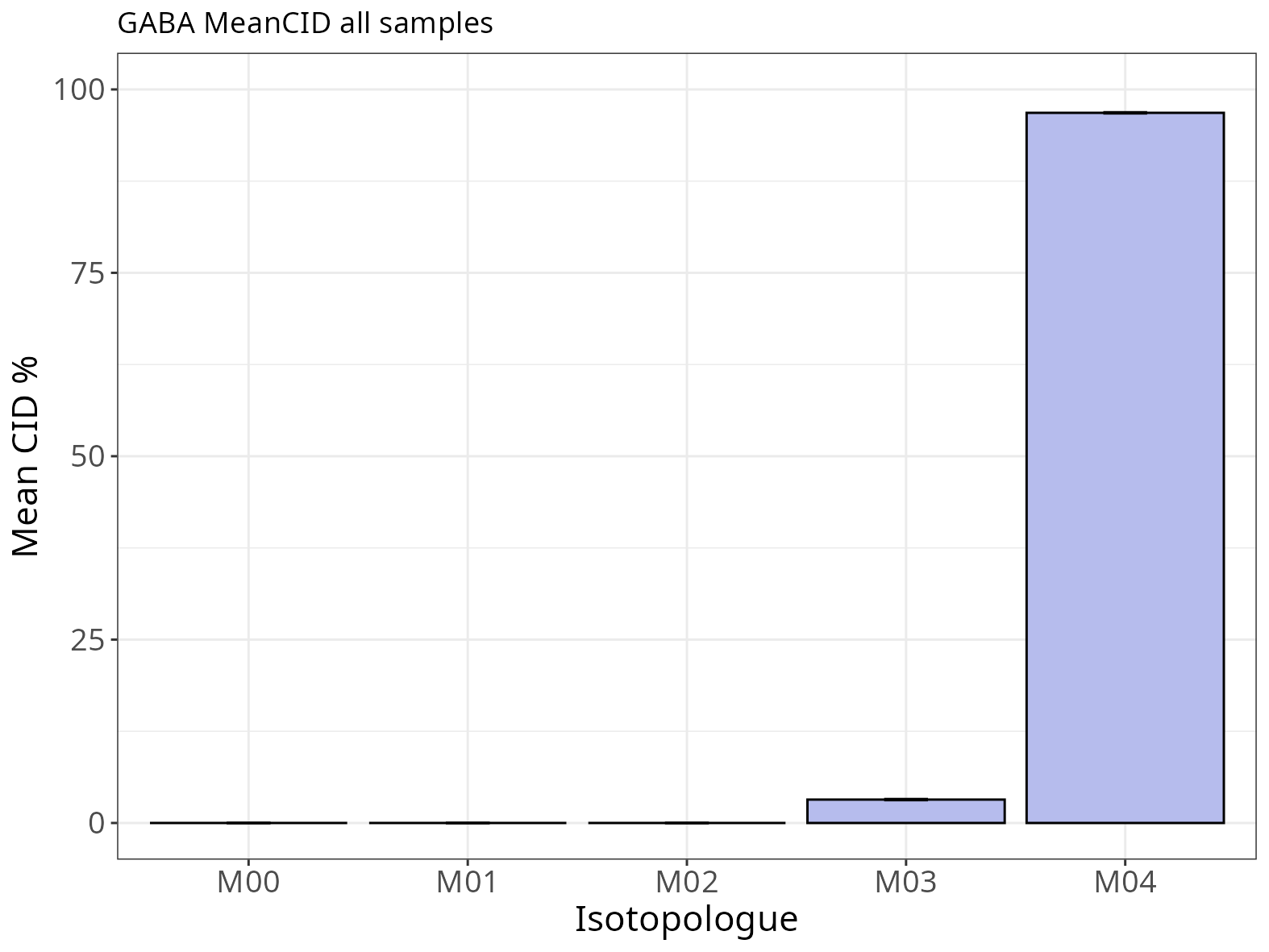

### CID_Met Cycle_SAM.png

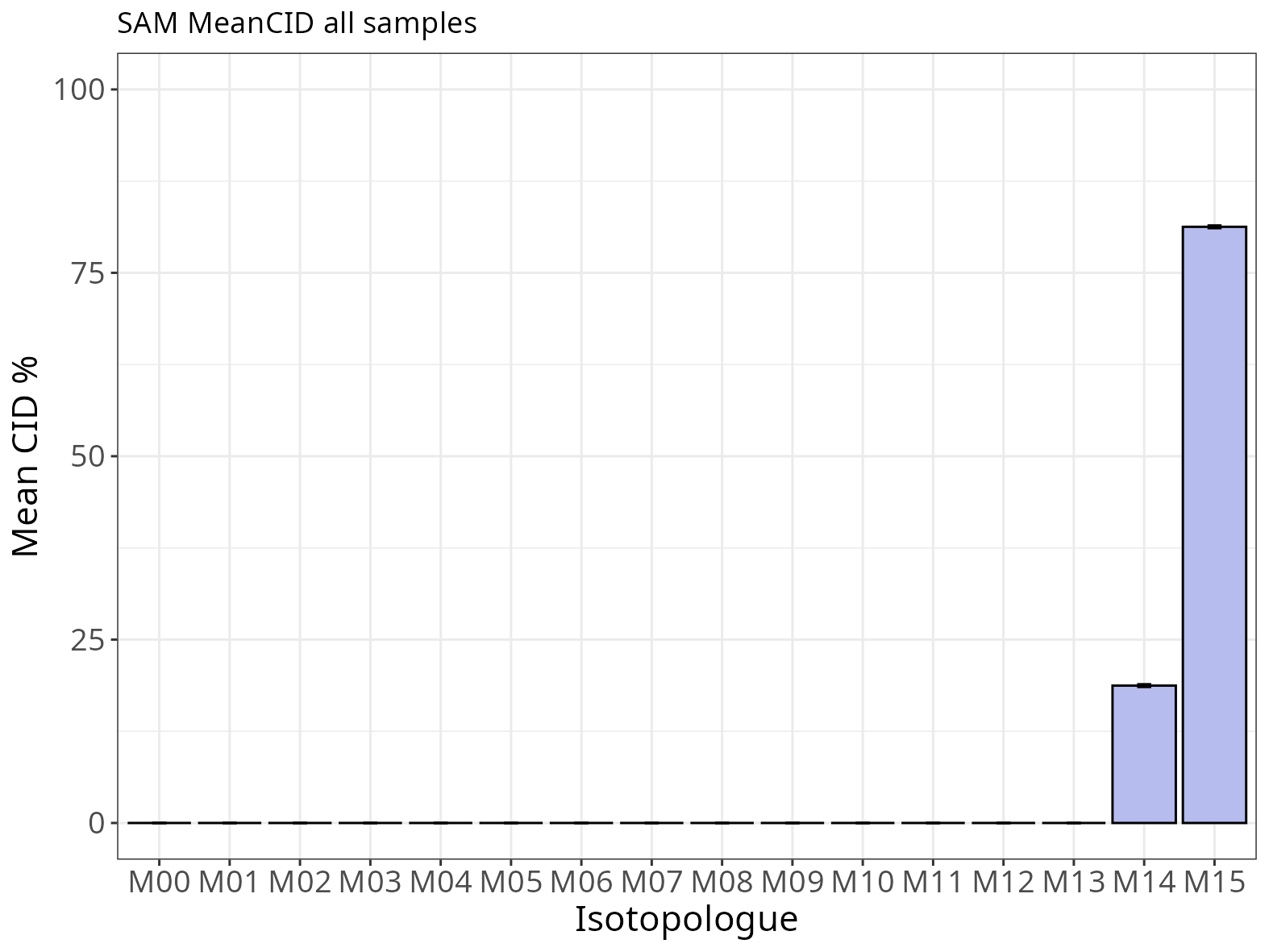

### CID_NoClass_3HMGCoA.png

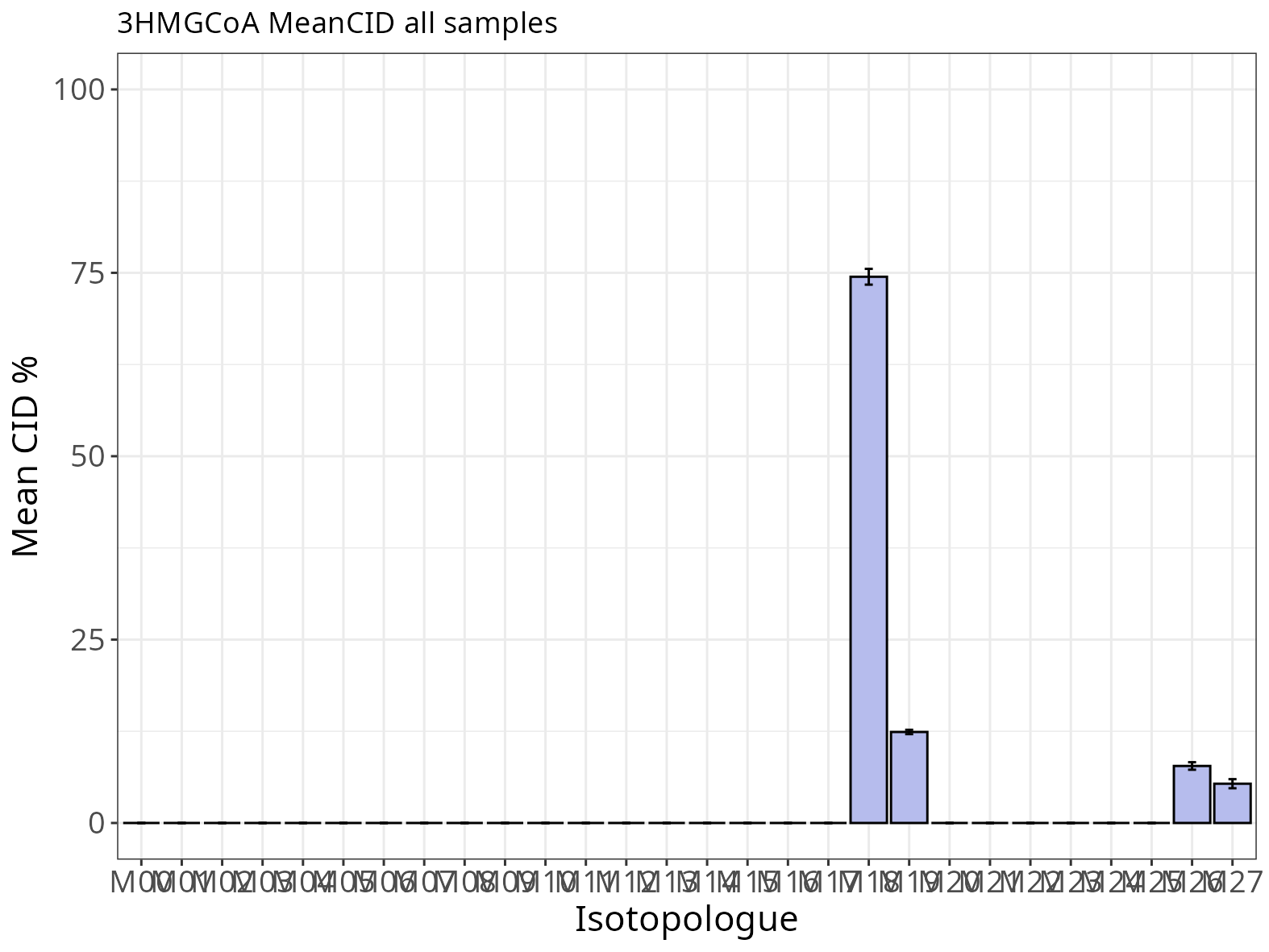

### CID_NoClass_AcetoAcCoA.png

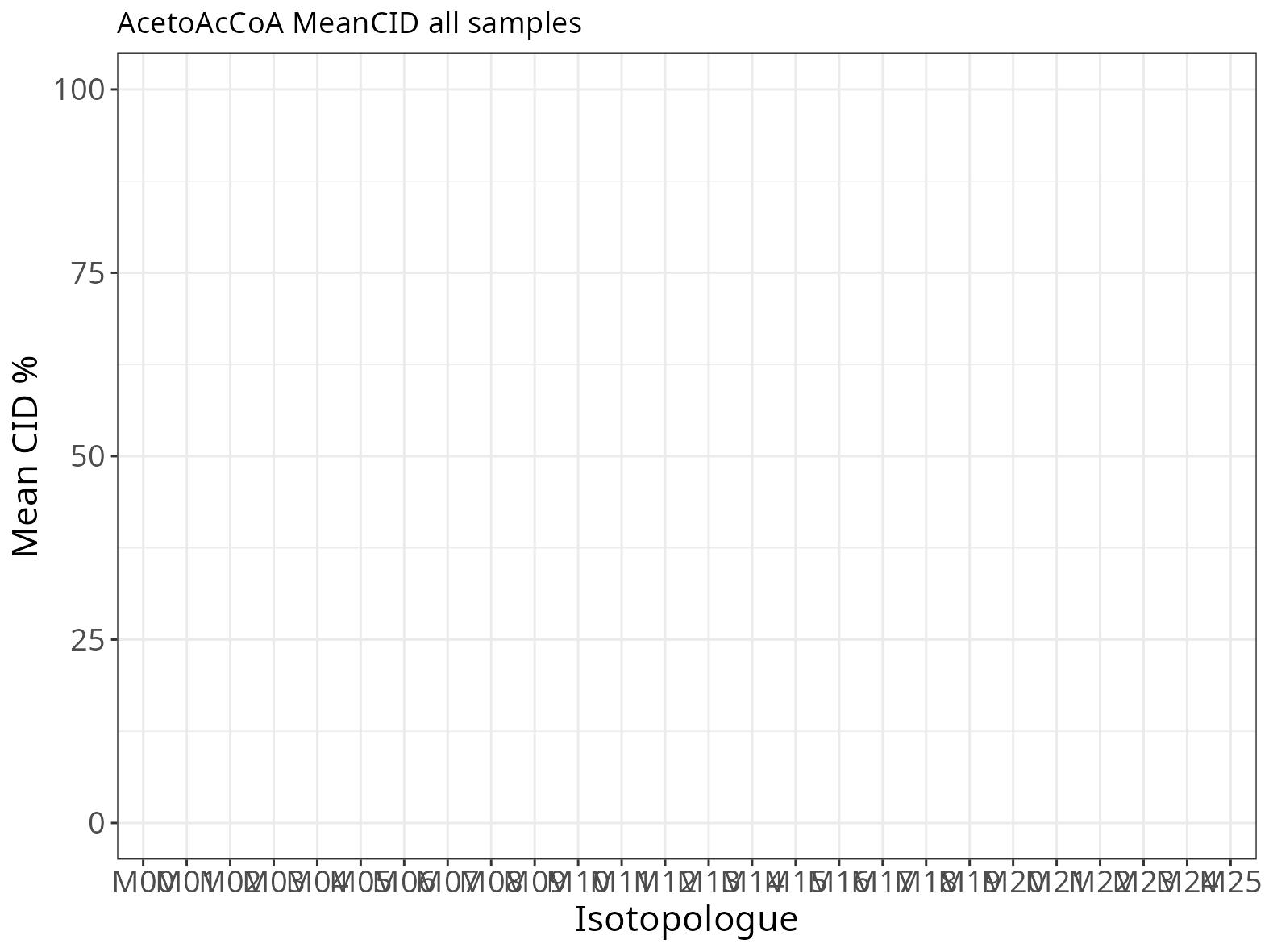

### CID_NoClass_AcetylCoA.png

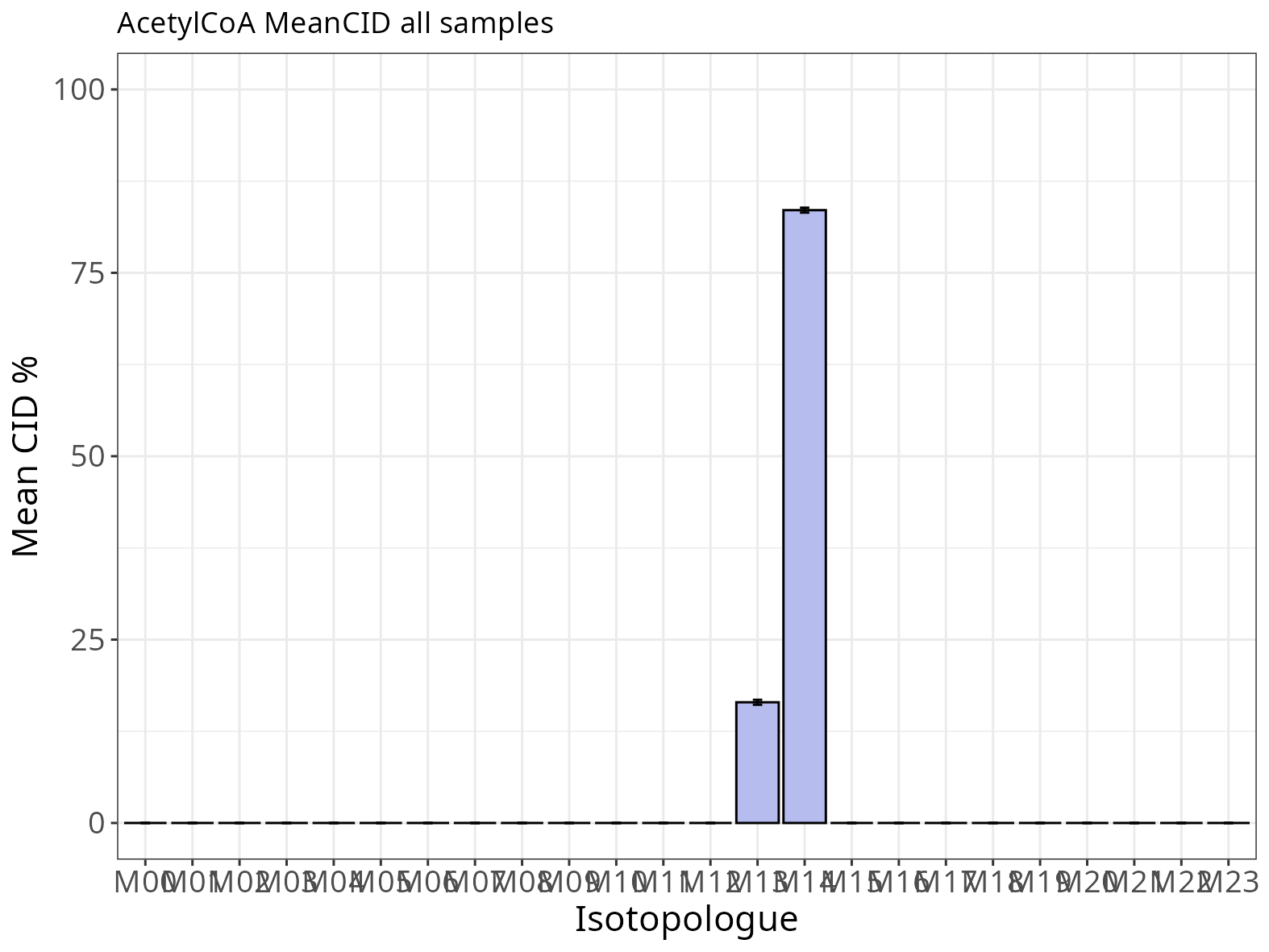

### CID_NoClass_ButyrylCoA.png

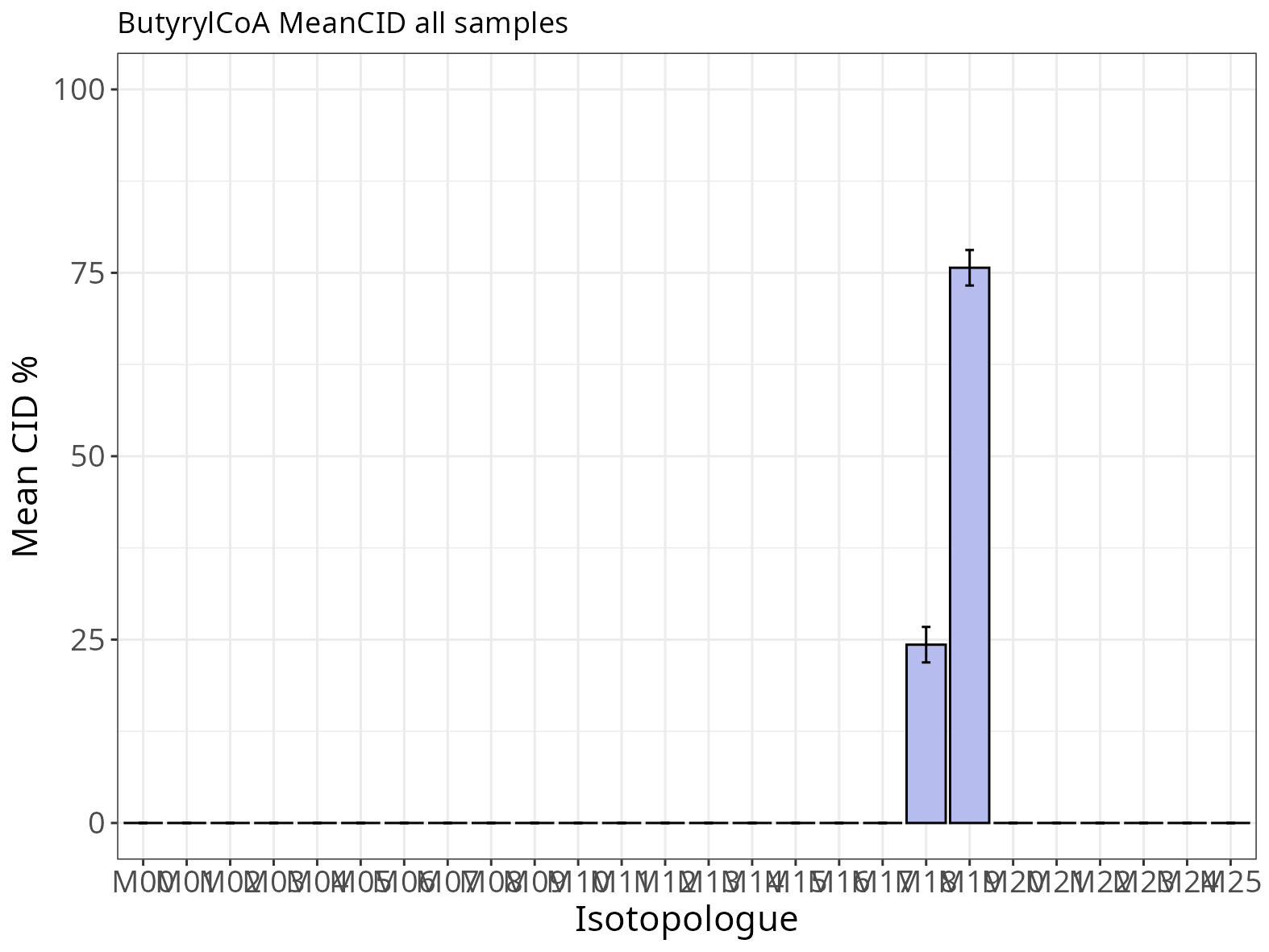

### CID_NoClass_CoASH.png

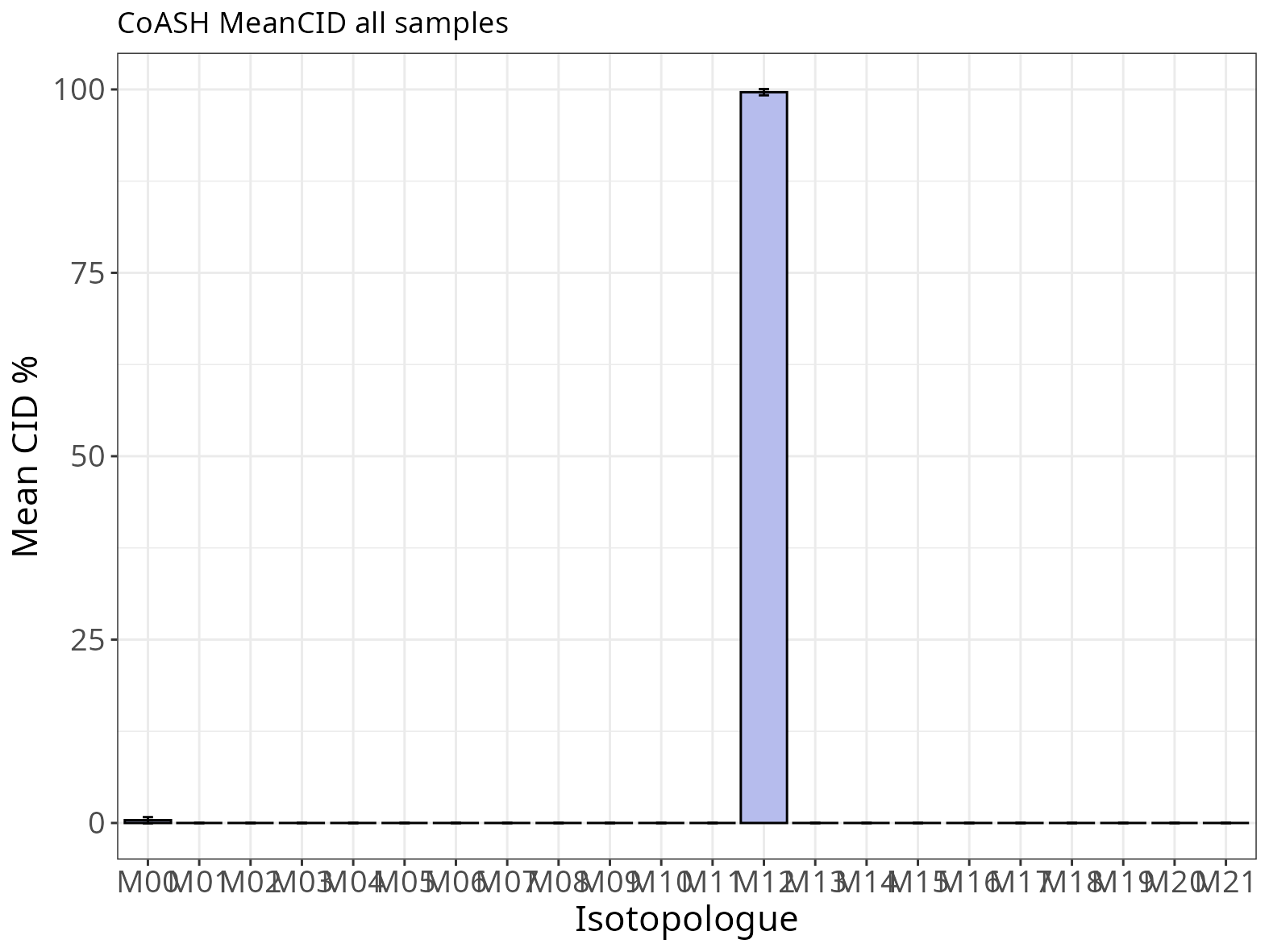

### CID_NoClass_CrotonylCoA.png

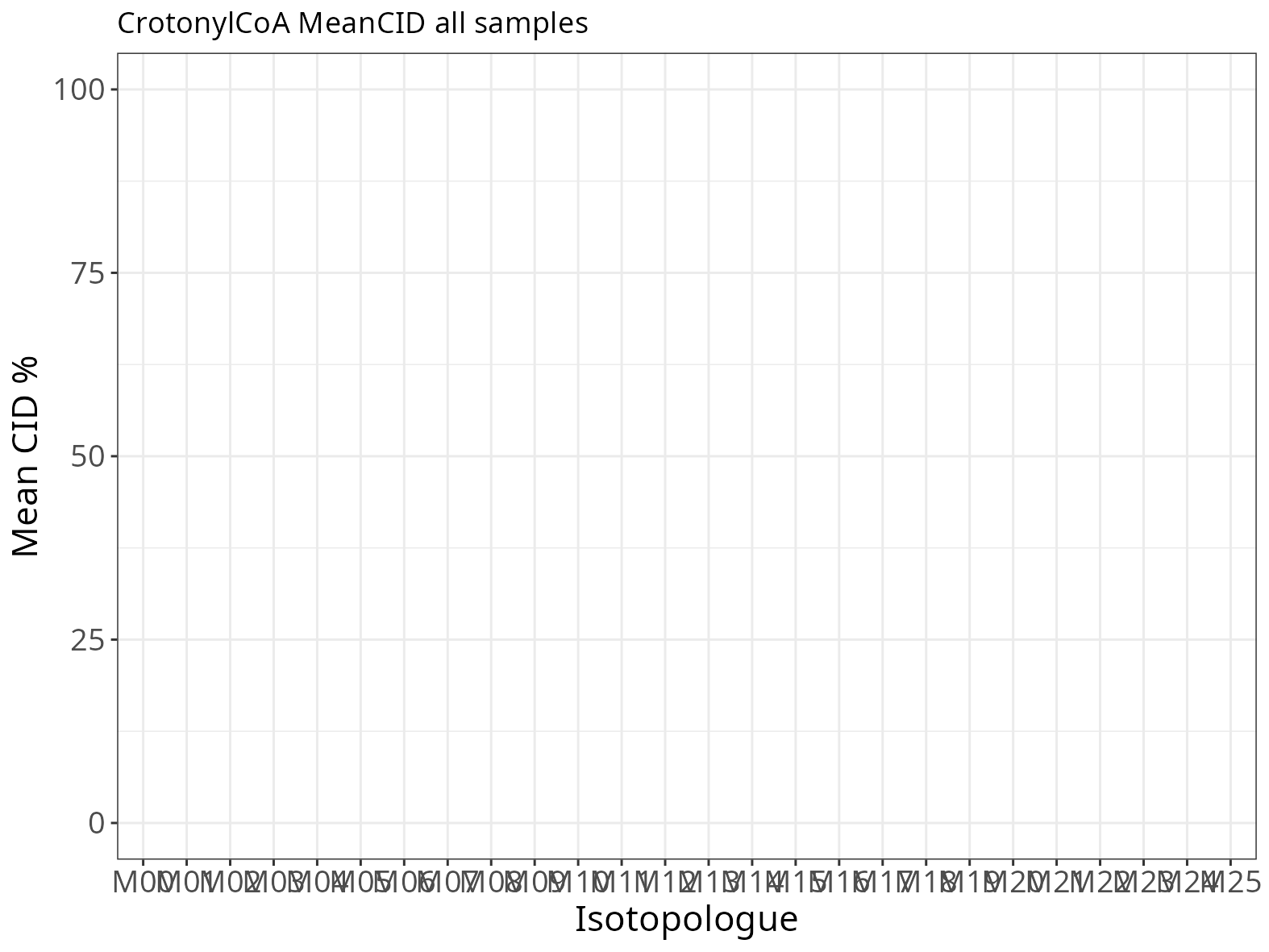

### CID_NoClass_HexanoylCoA.png

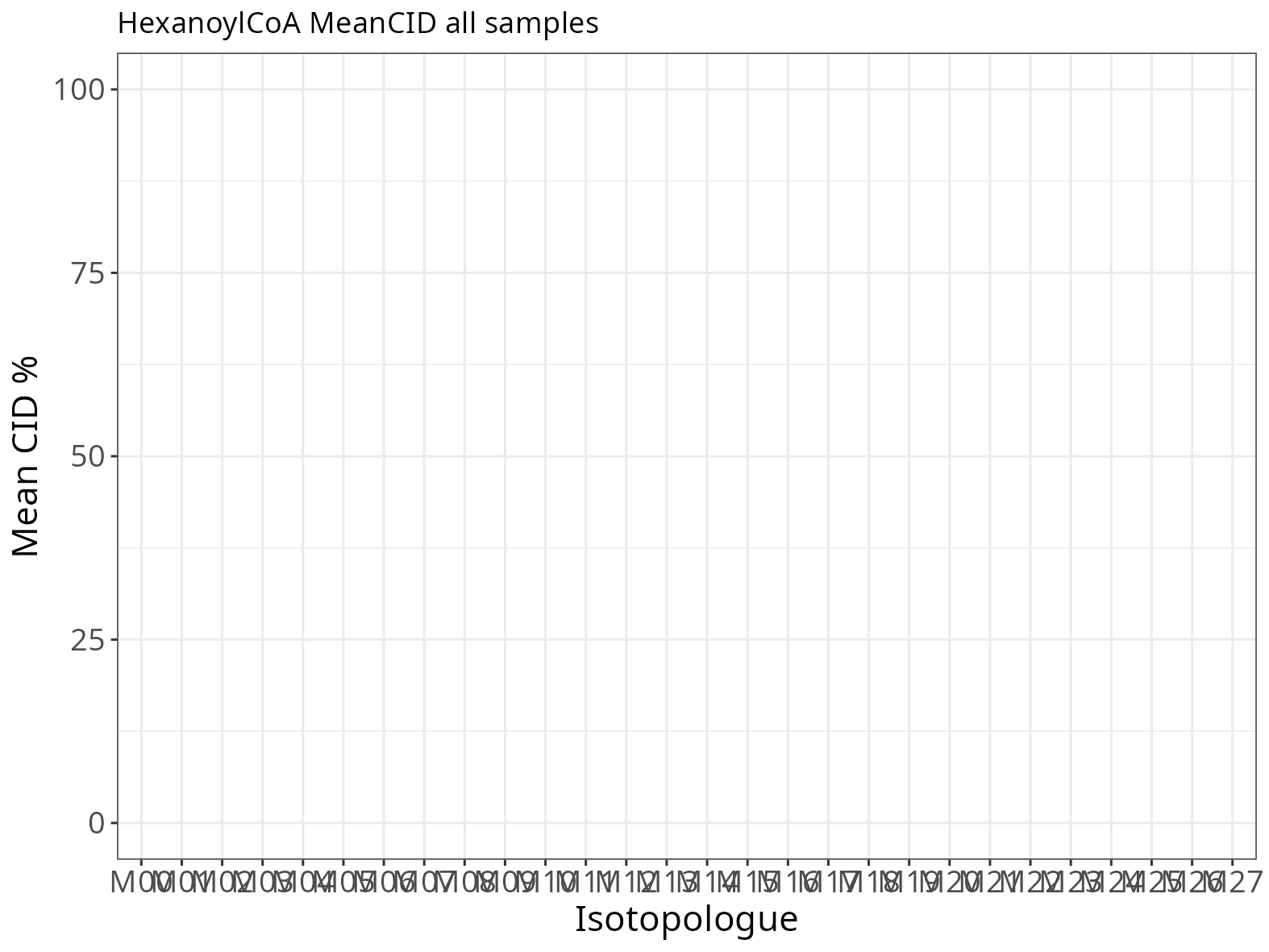

### CID_NoClass_MalonylCoA.png

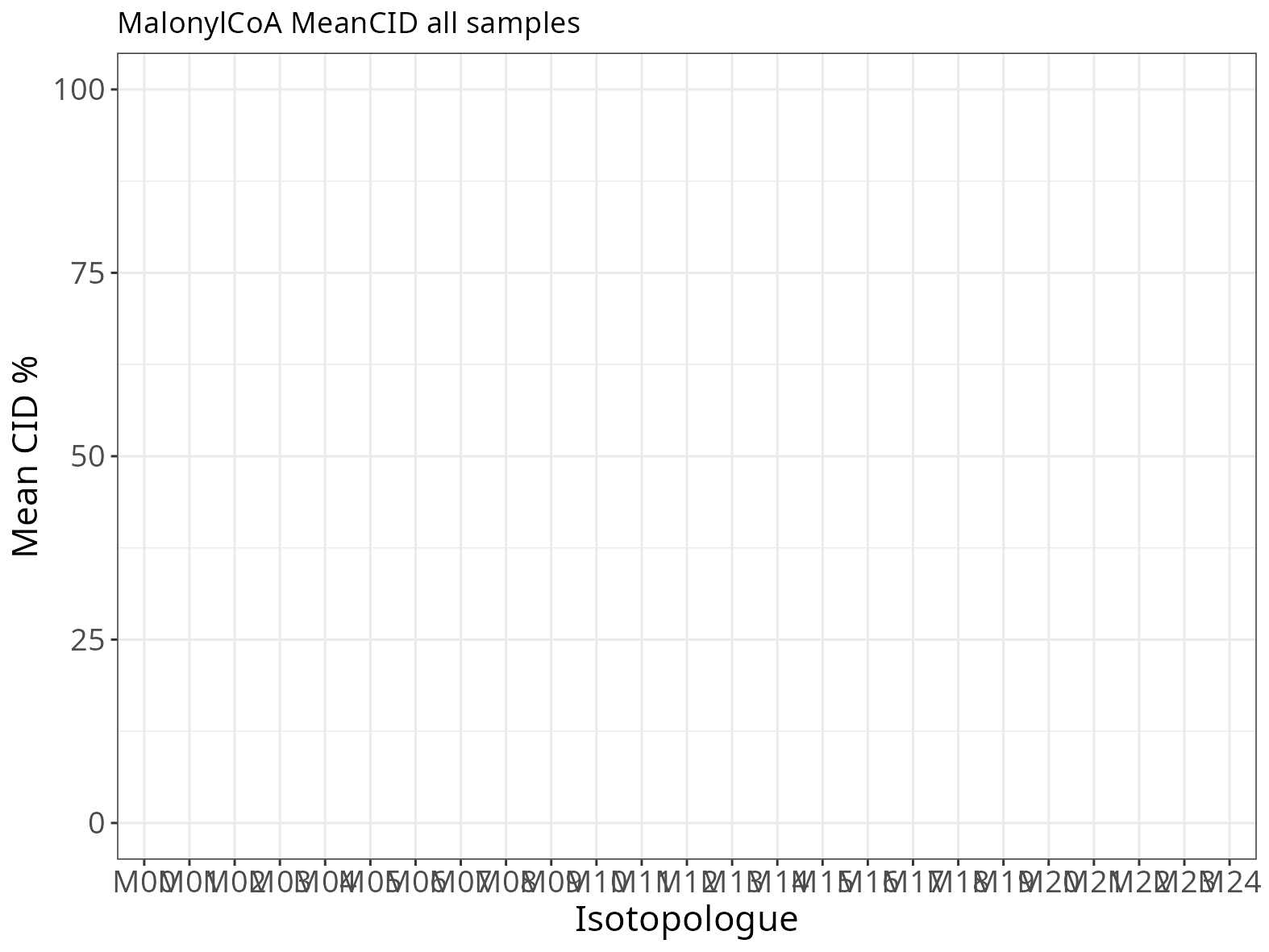

### CID_NoClass_mMalonylCoA.png

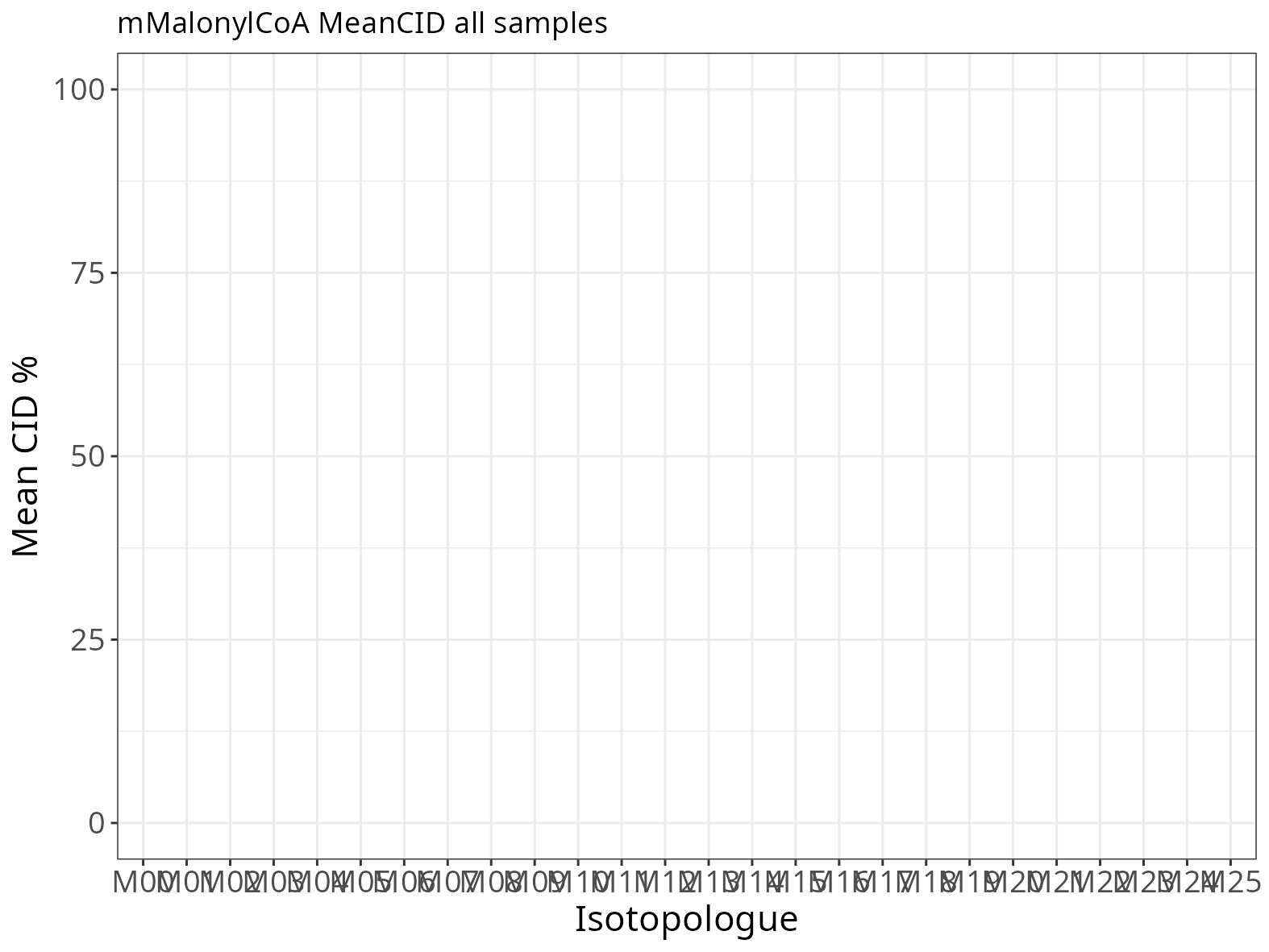

### CID_NoClass_OctanoylCoA.png

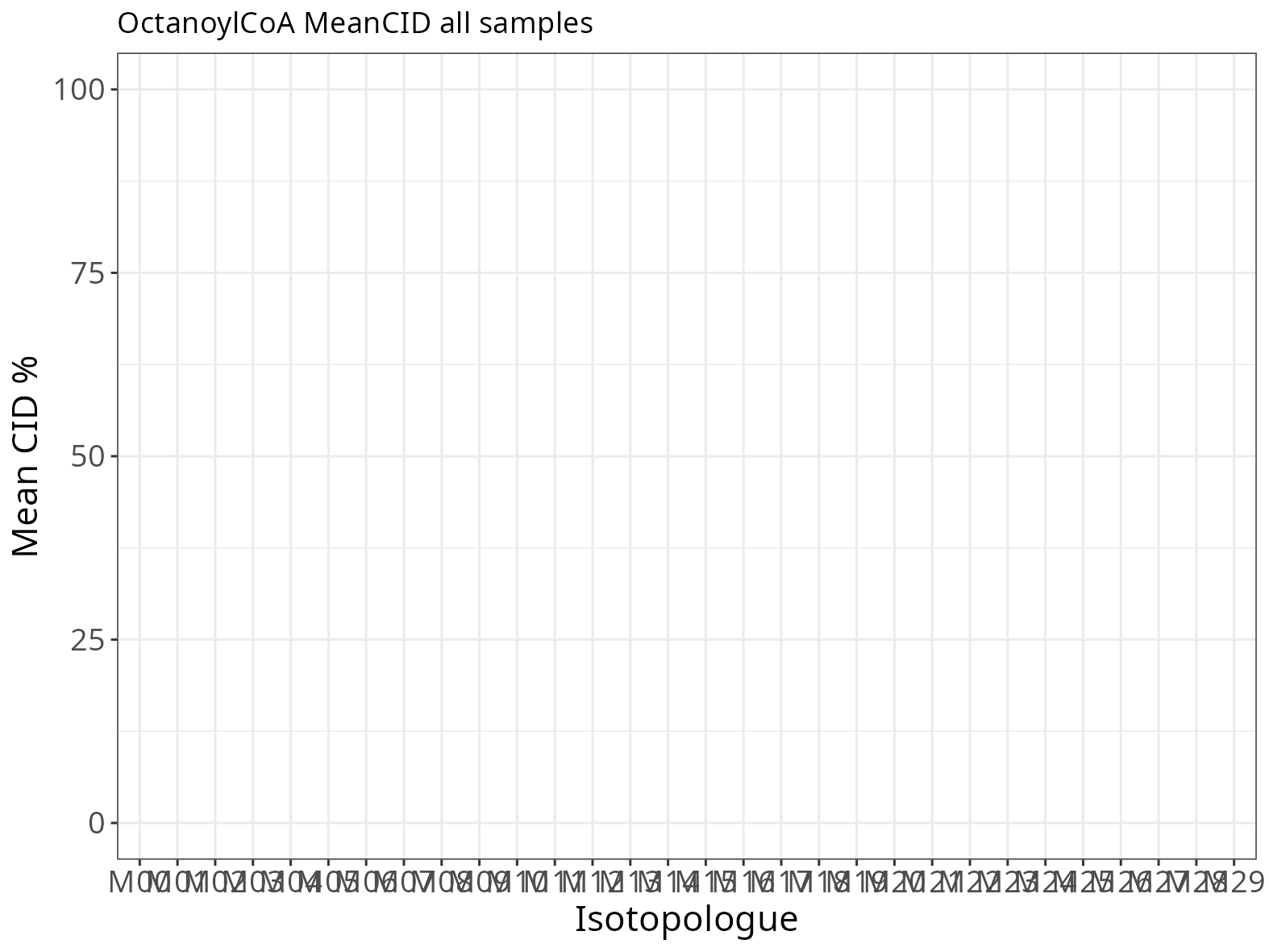

### CID_NoClass_OHButyrylCoA.png

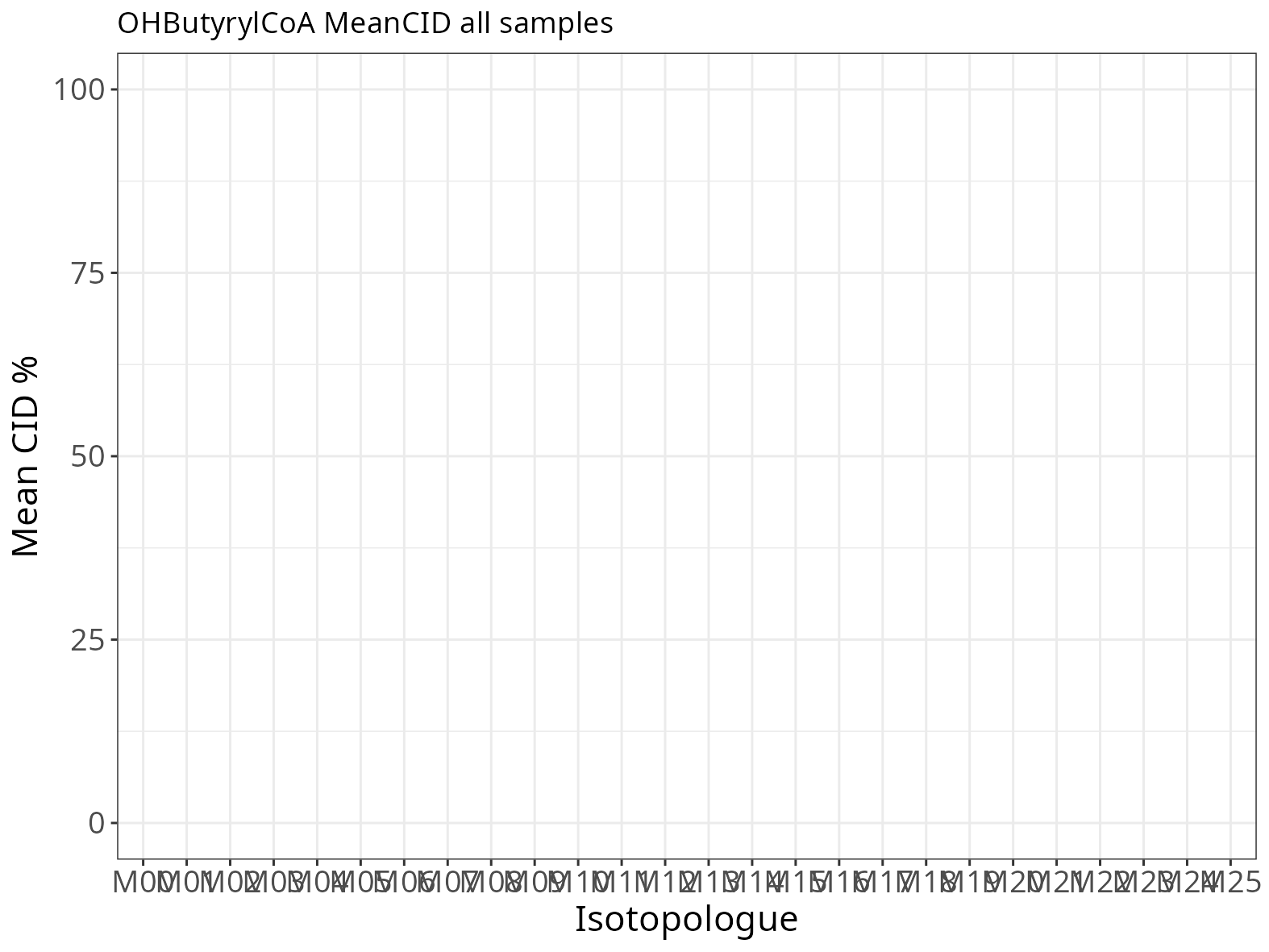

### CID_NoClass_OHPropCoA.png

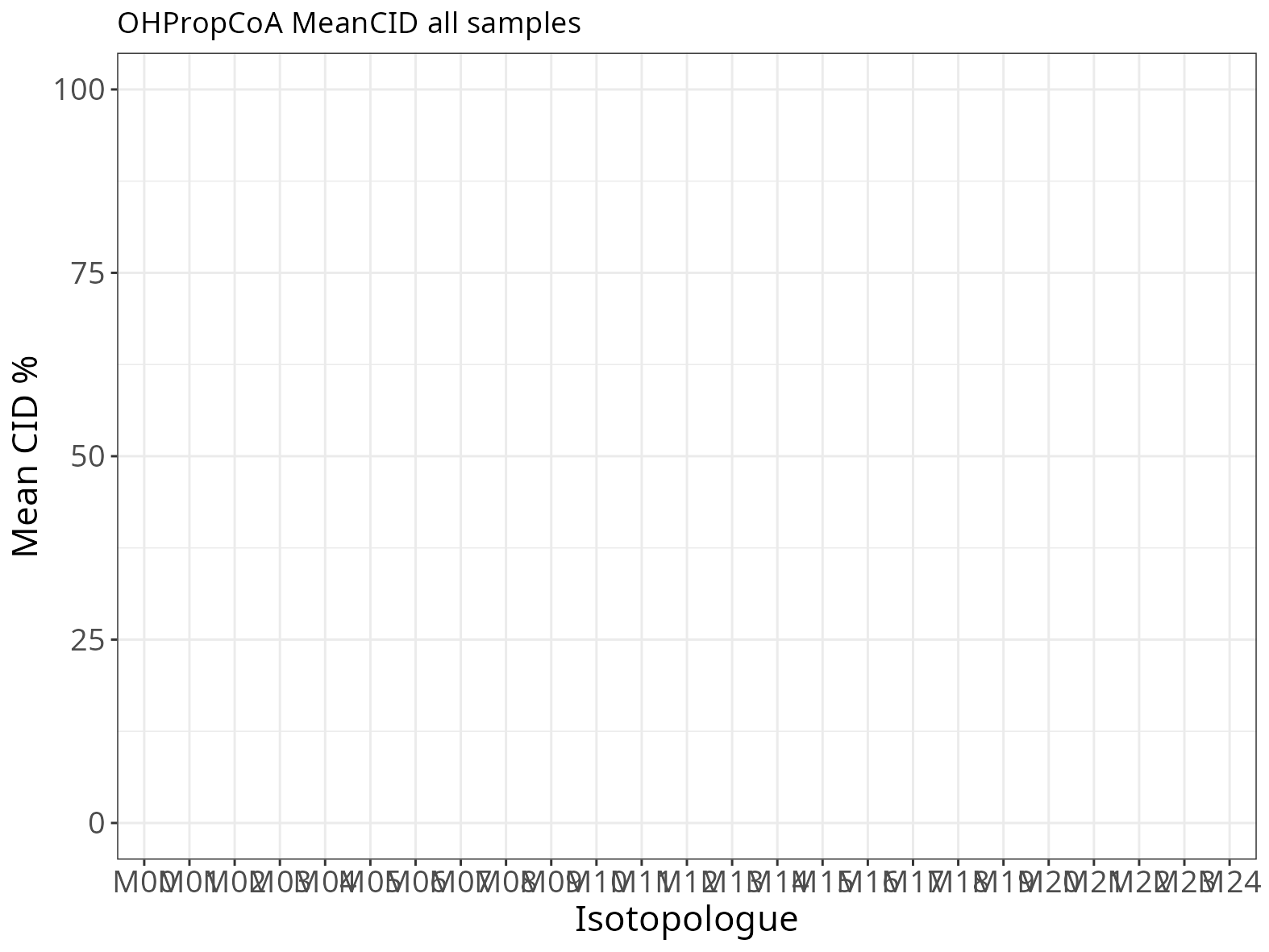

### CID_NoClass_PropCoA.png

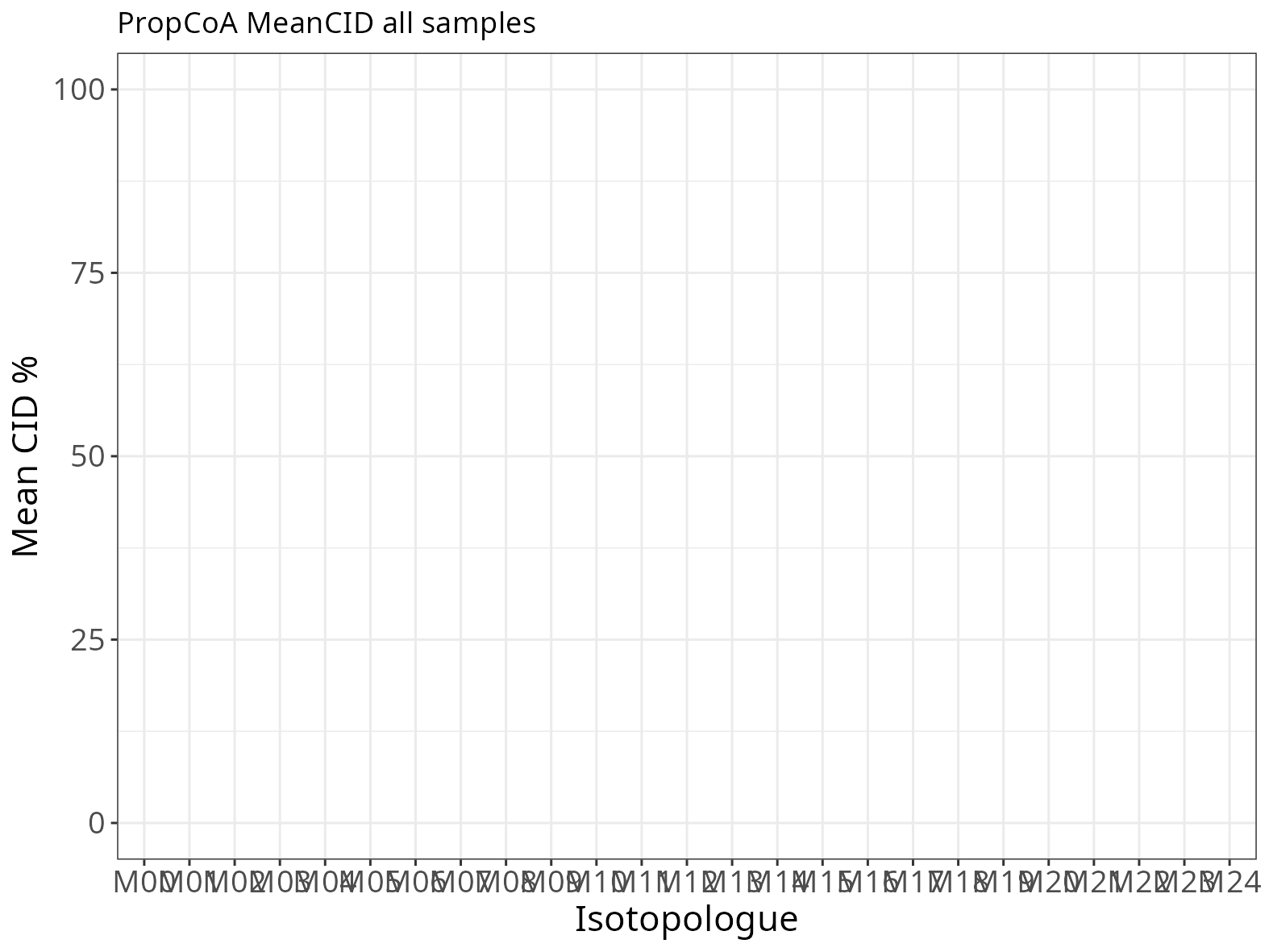

### CID_NoClass_SuccinylCoA.png

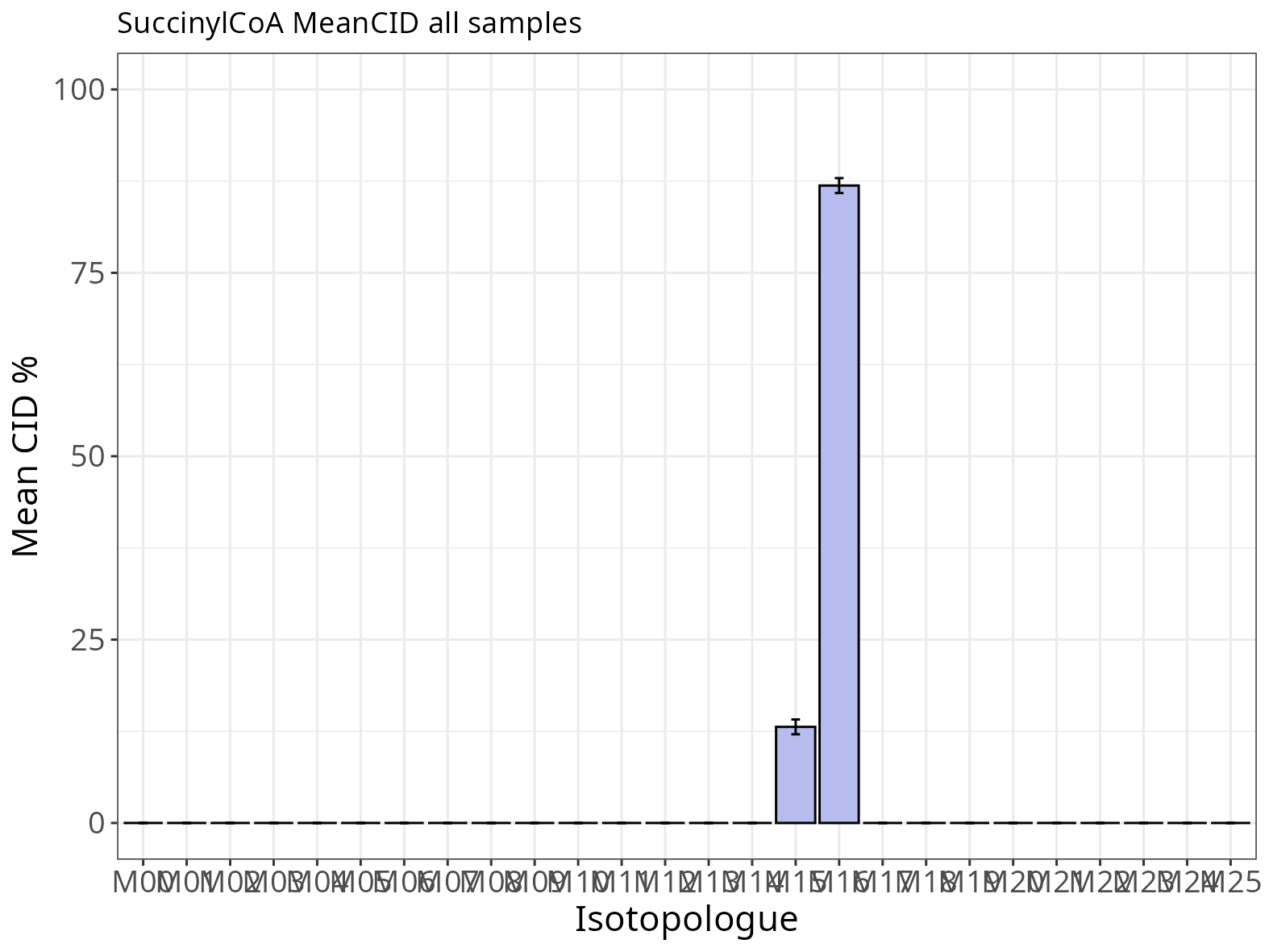

### CID_Others_Ketoleucine.png

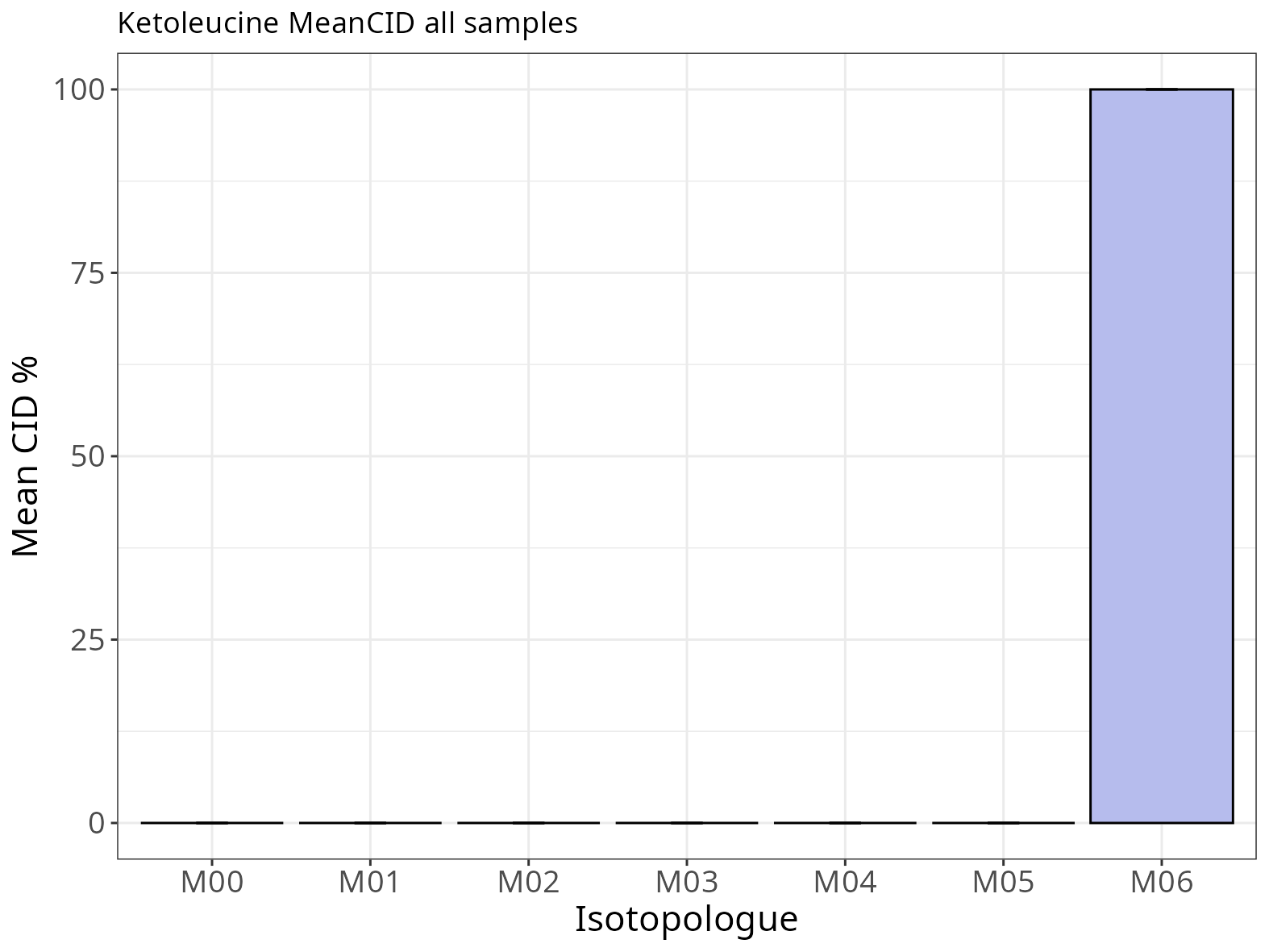

### CID_SAO_Adipate.png

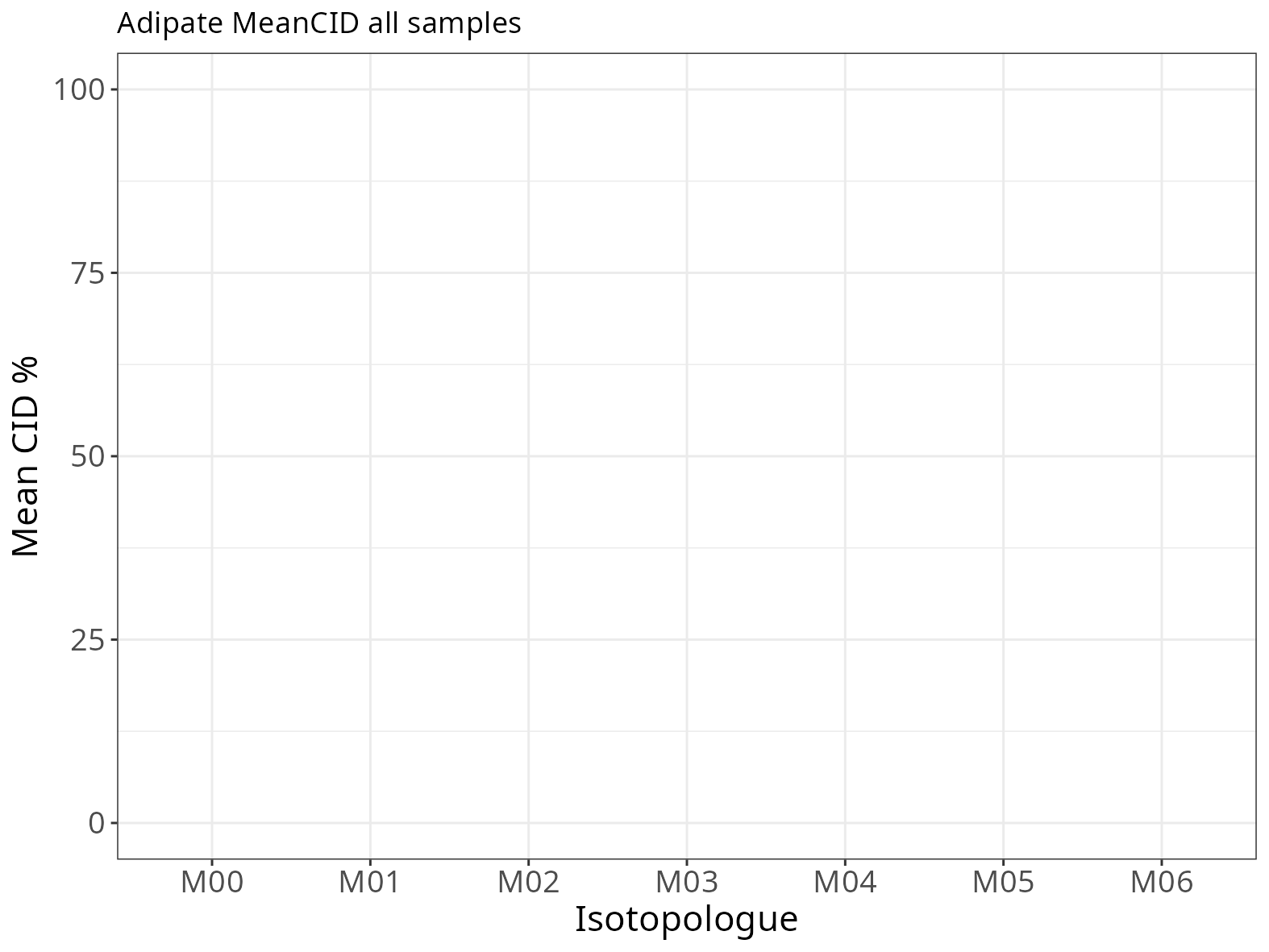

### CID_SAO_Citrate.png

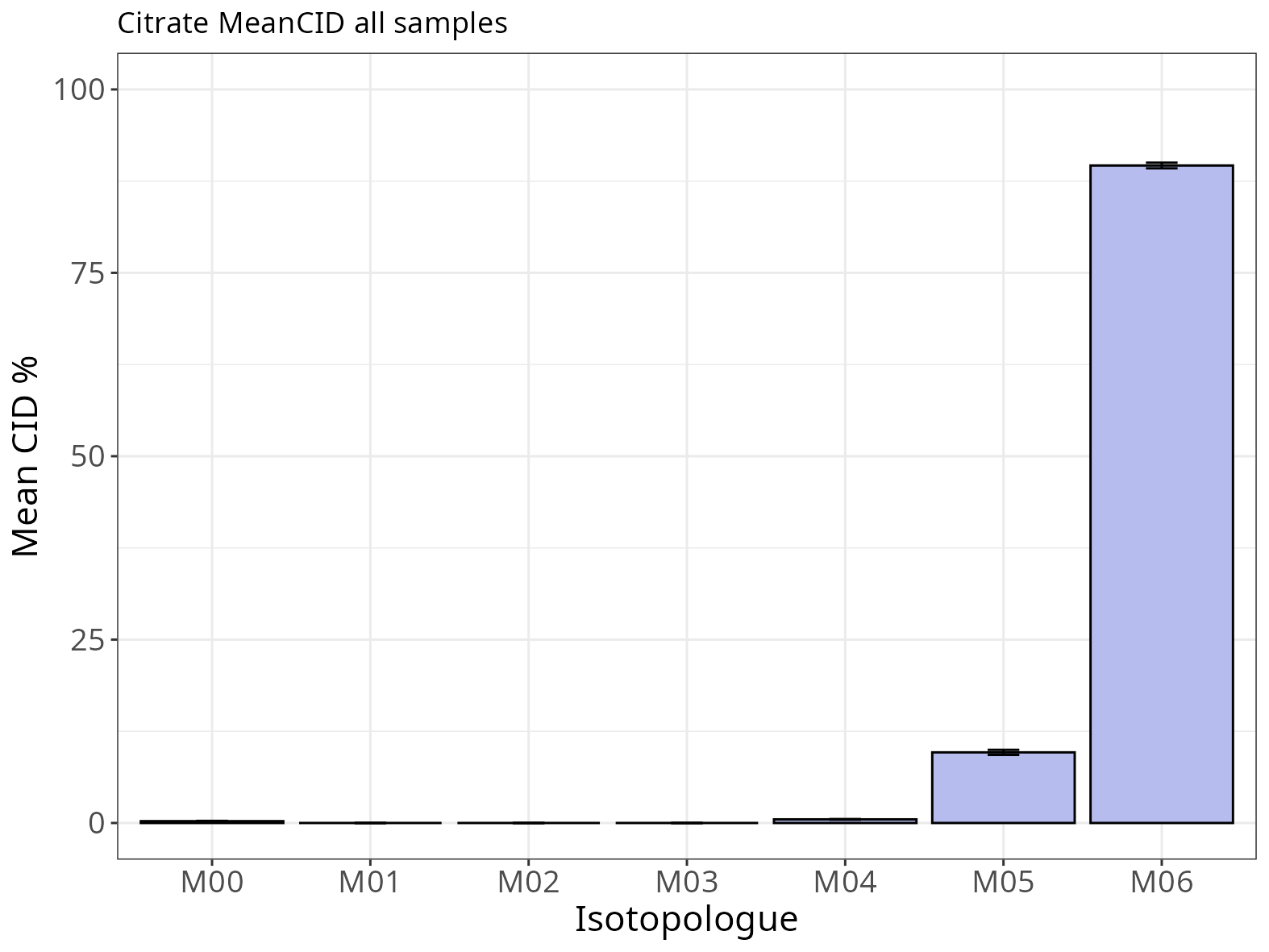

### CID_SAO_Isocit.png

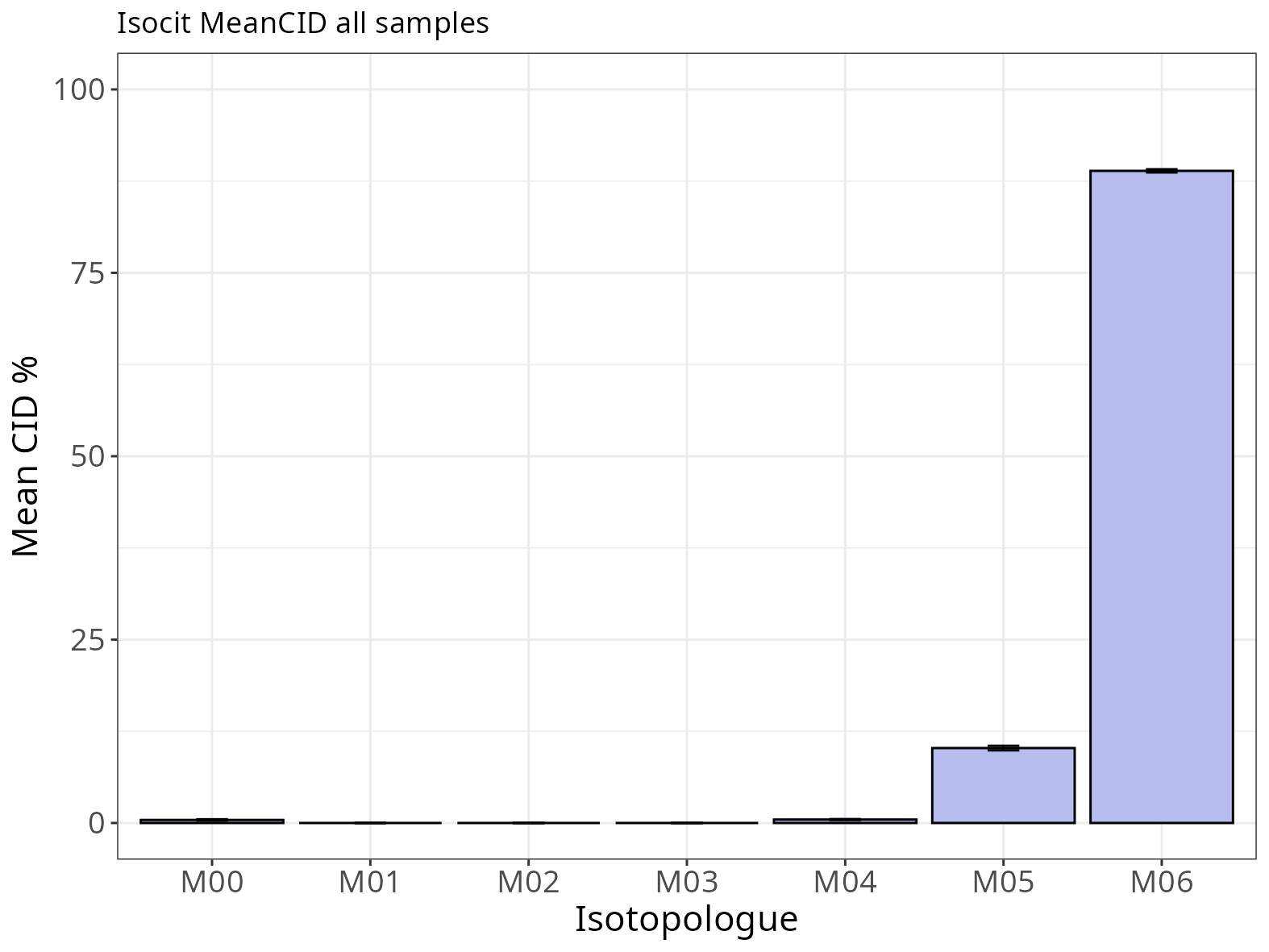

### CID_SAO_Orotate.png

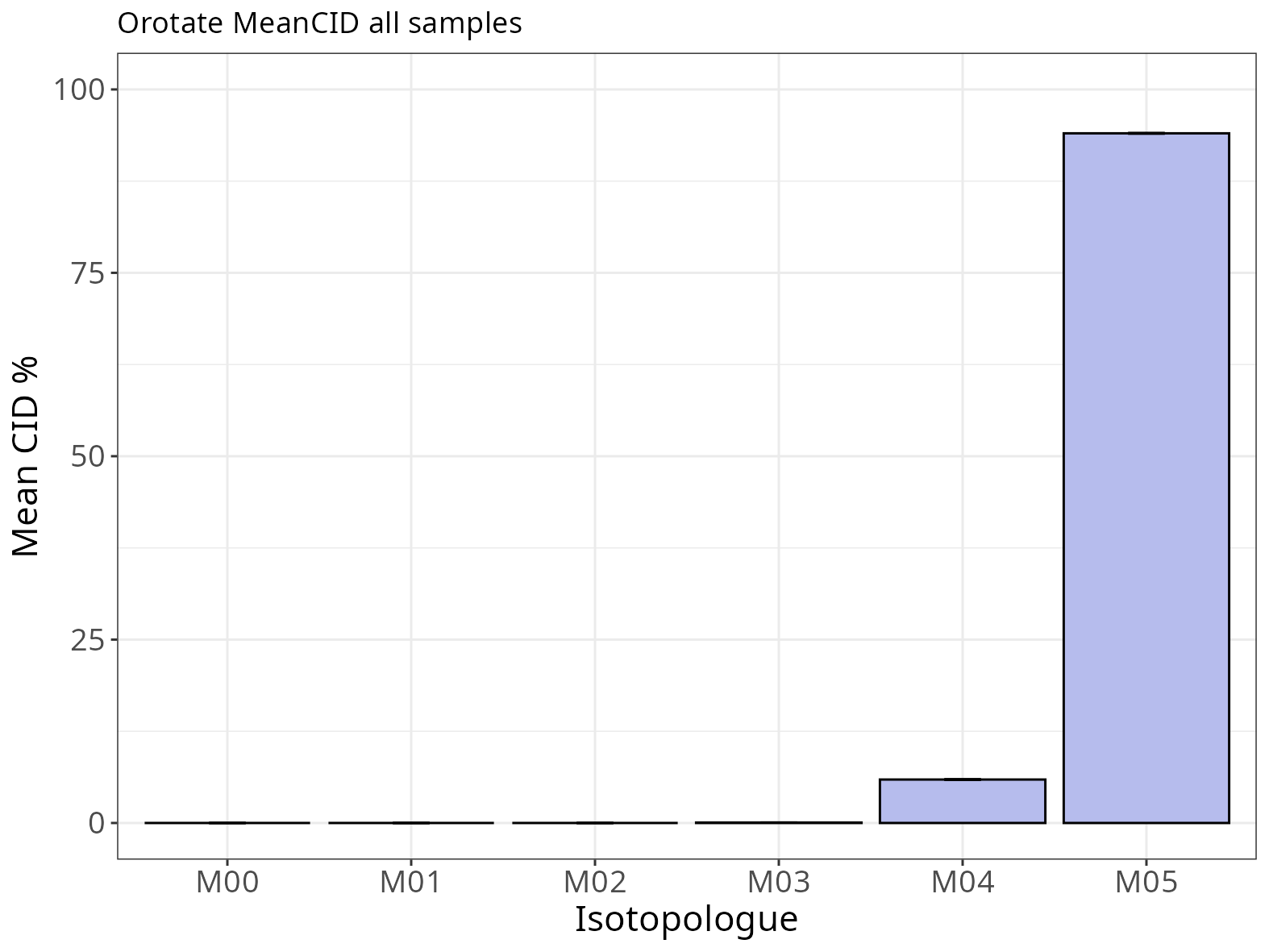

### CID_SAO_Pyruvate.png

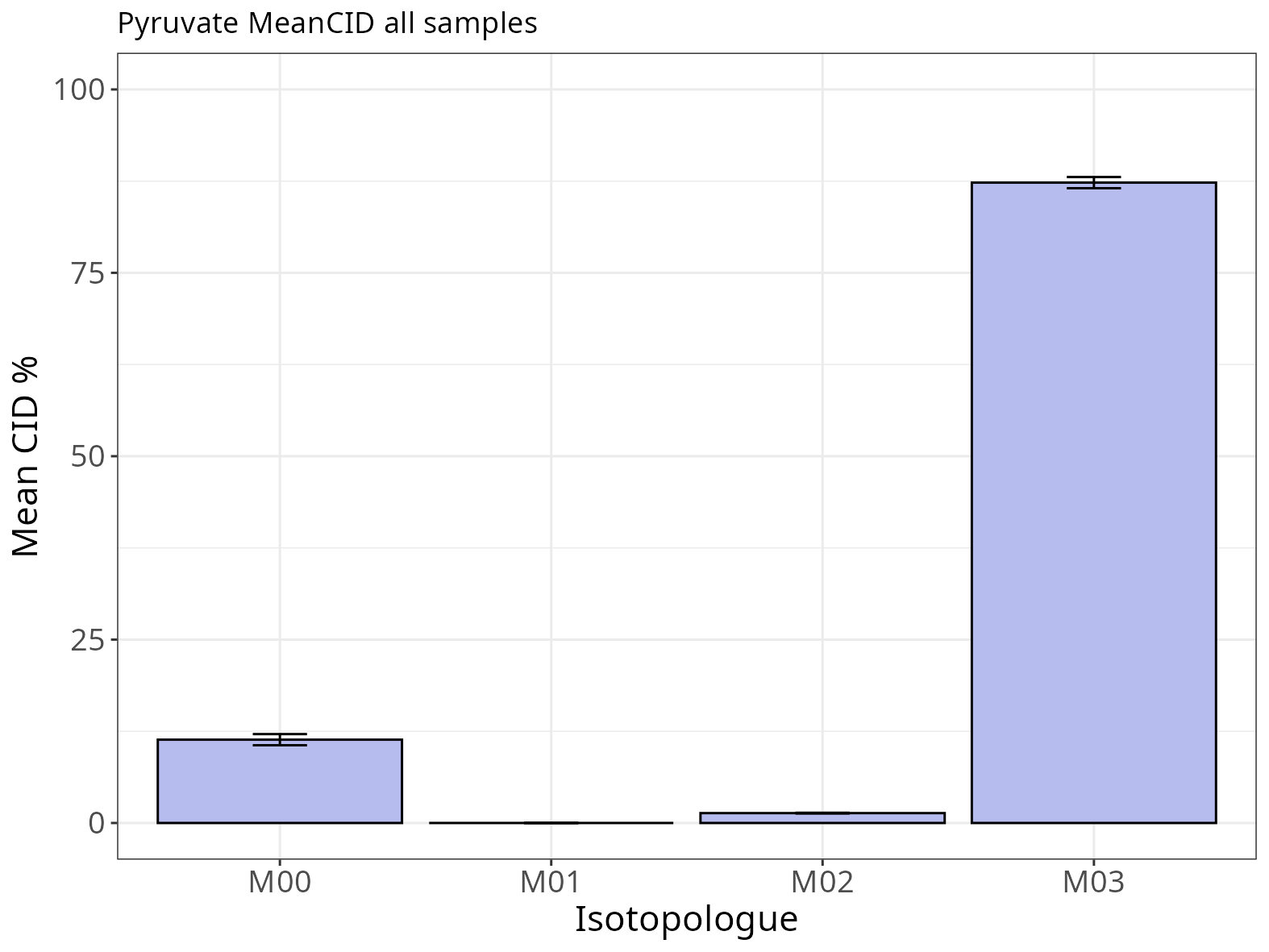

### CID_SAO_Quinate.png

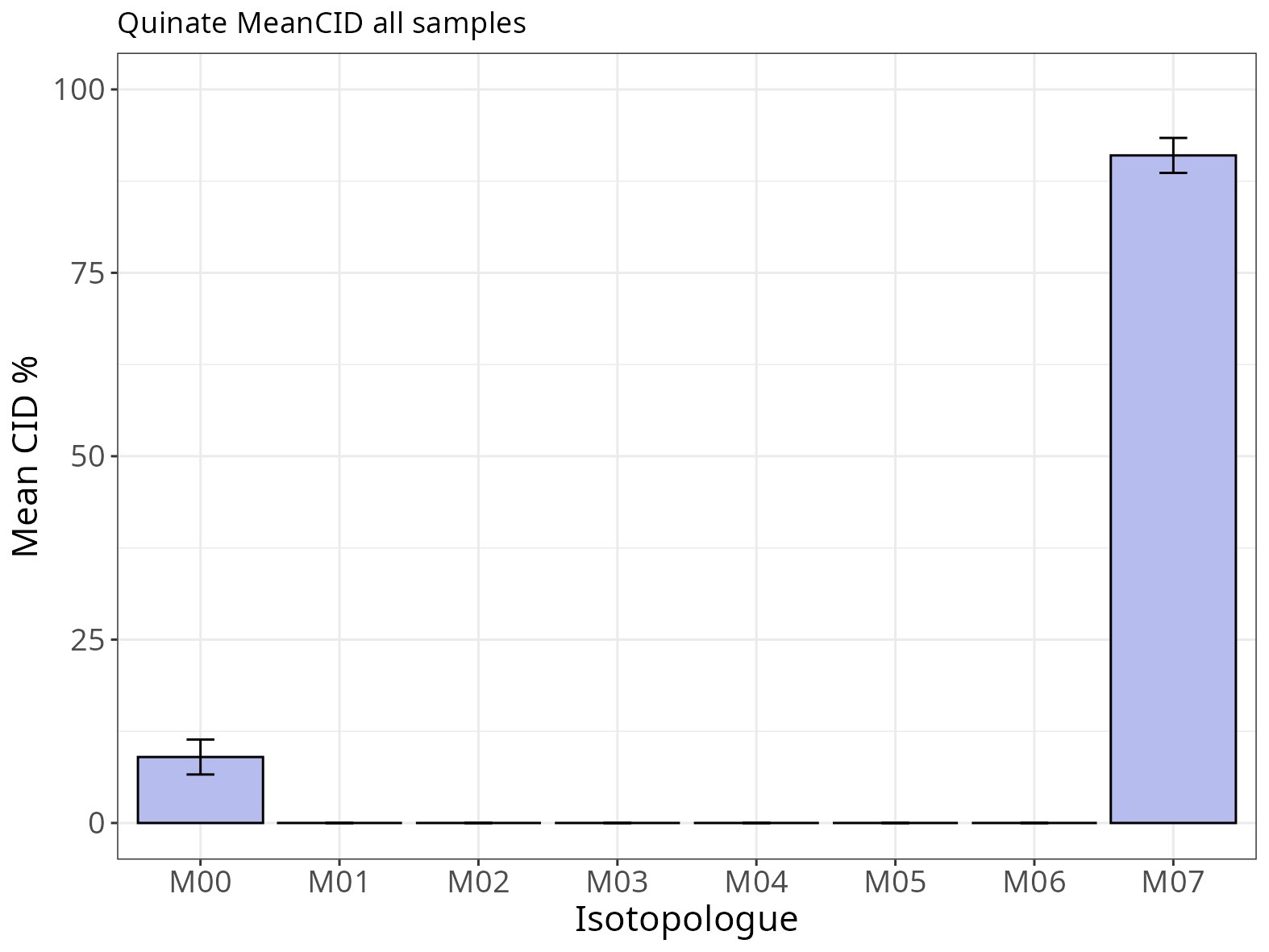

### CID_SCP_GlcN6P.png

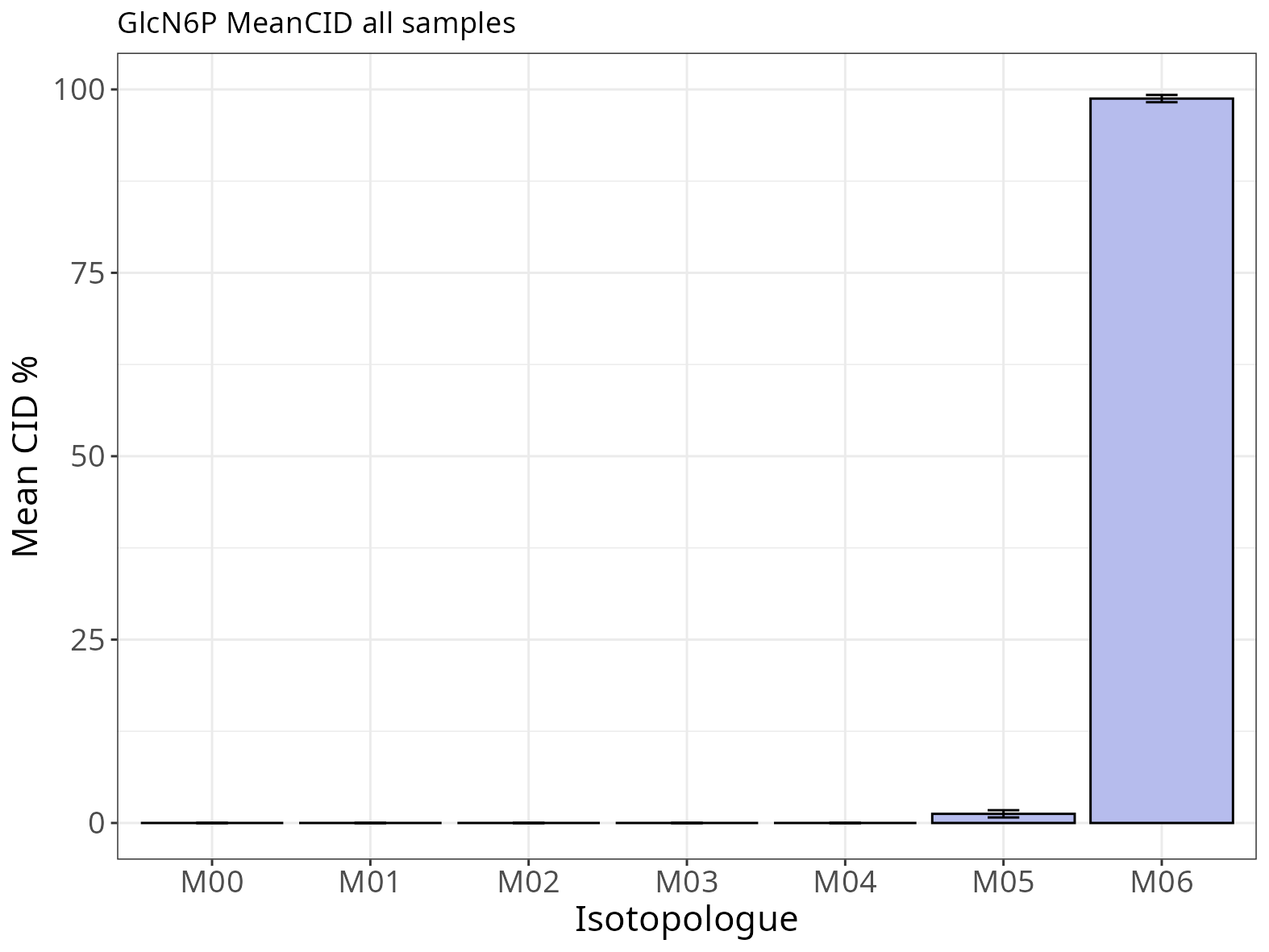

### CID_SCP_Rib1P.png

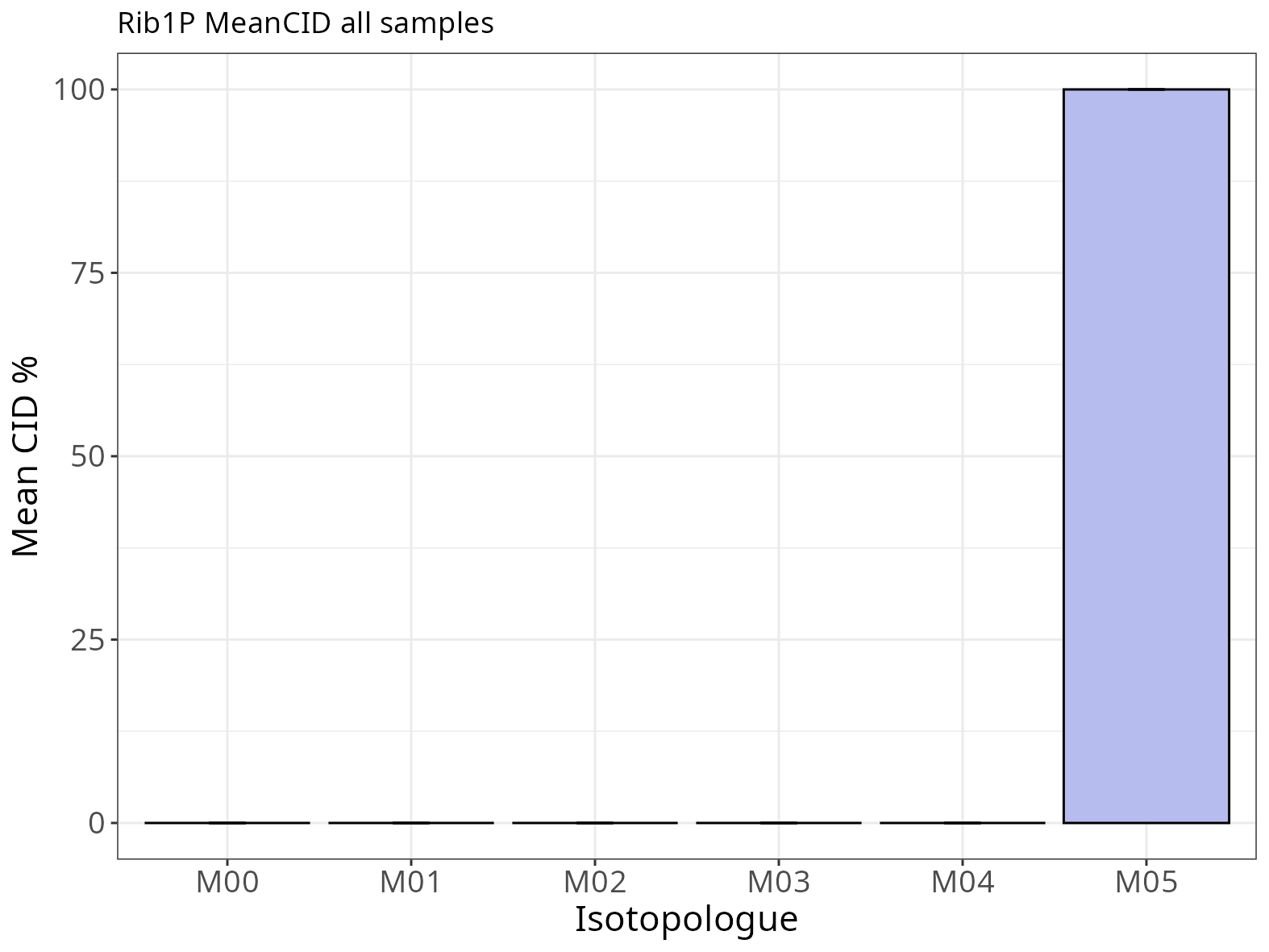

### CID_SCP_Sed7P.png

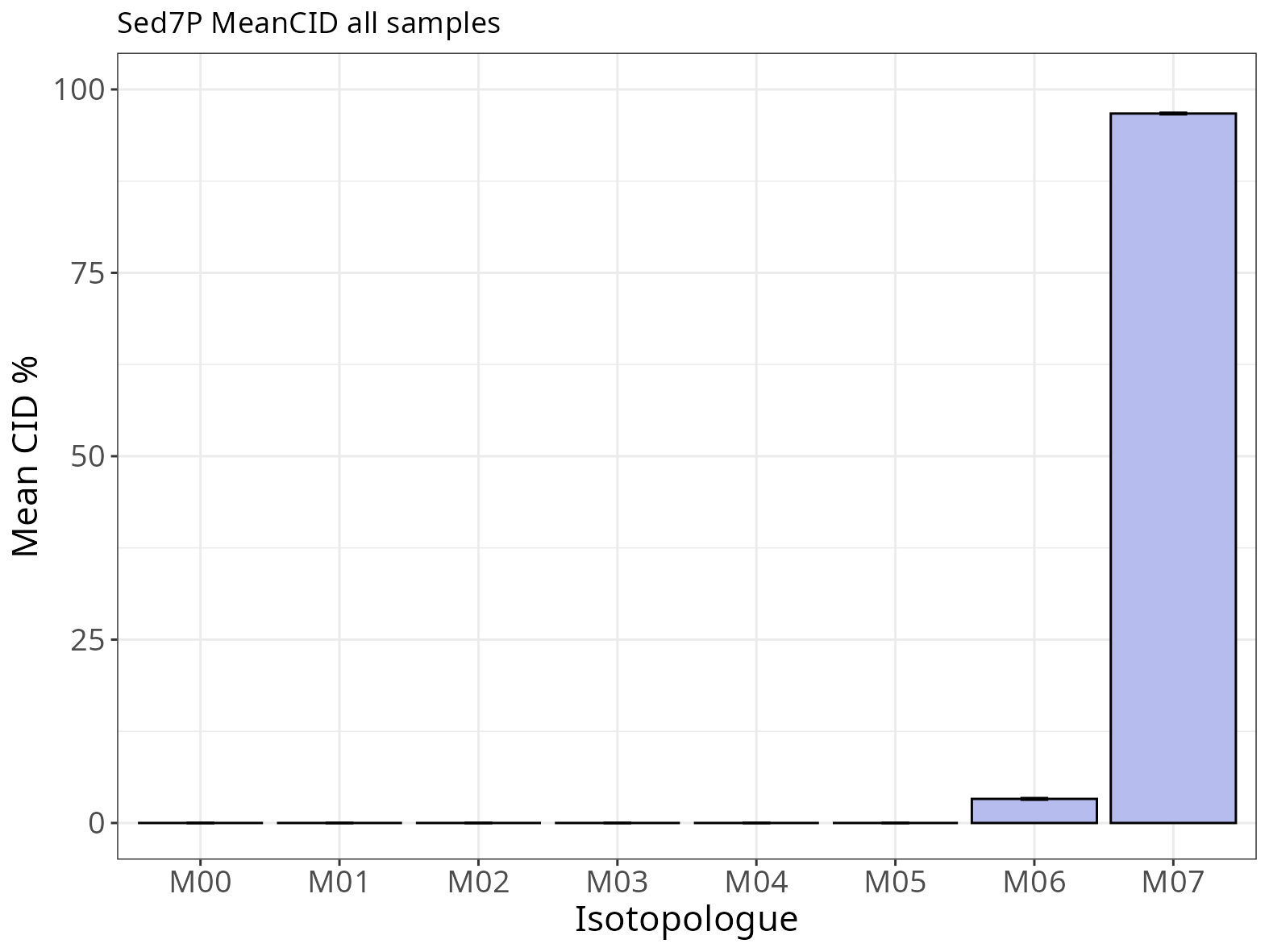

### CID_SN_ADP.png

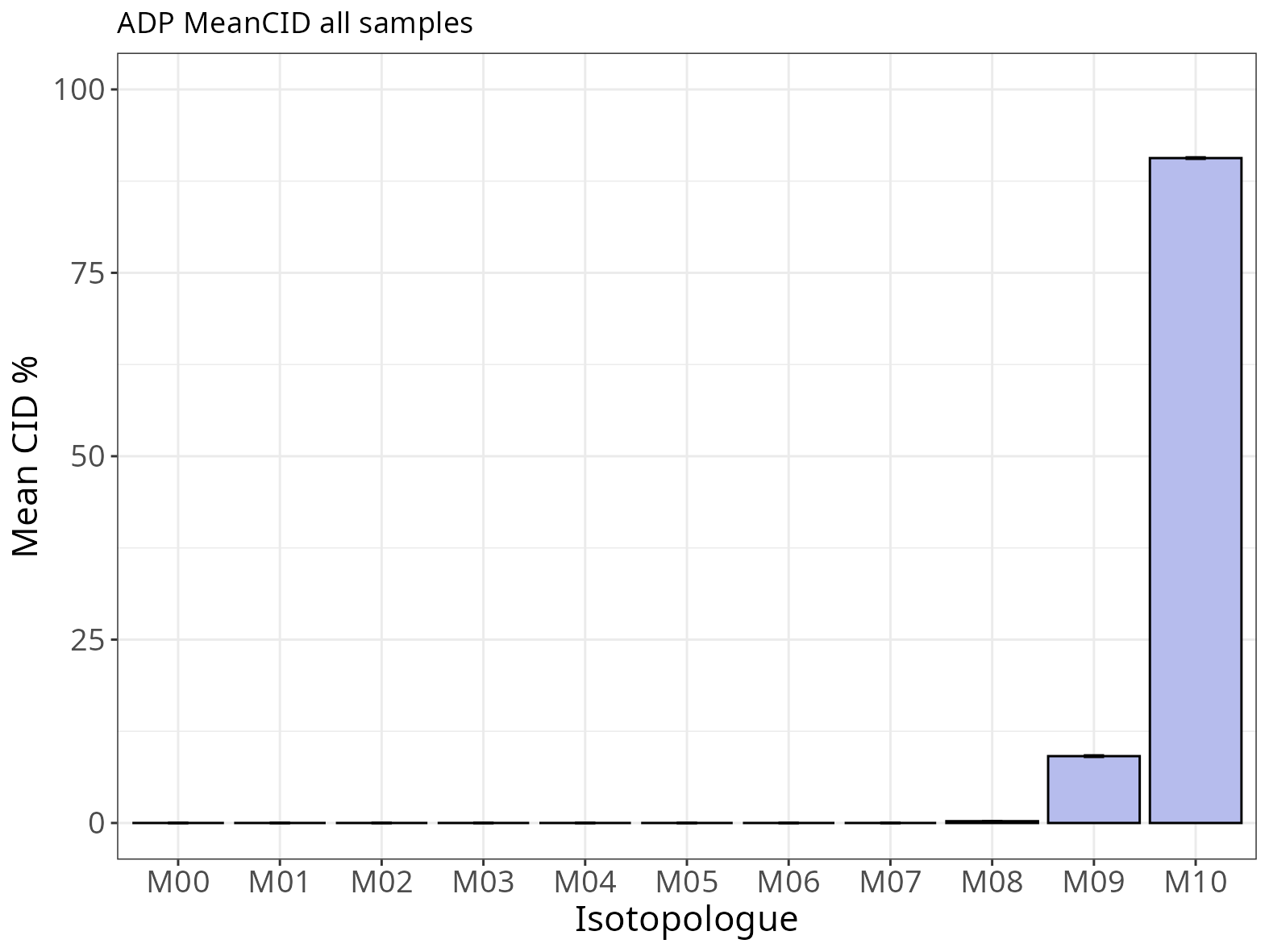

### CID_SN_AMP.png

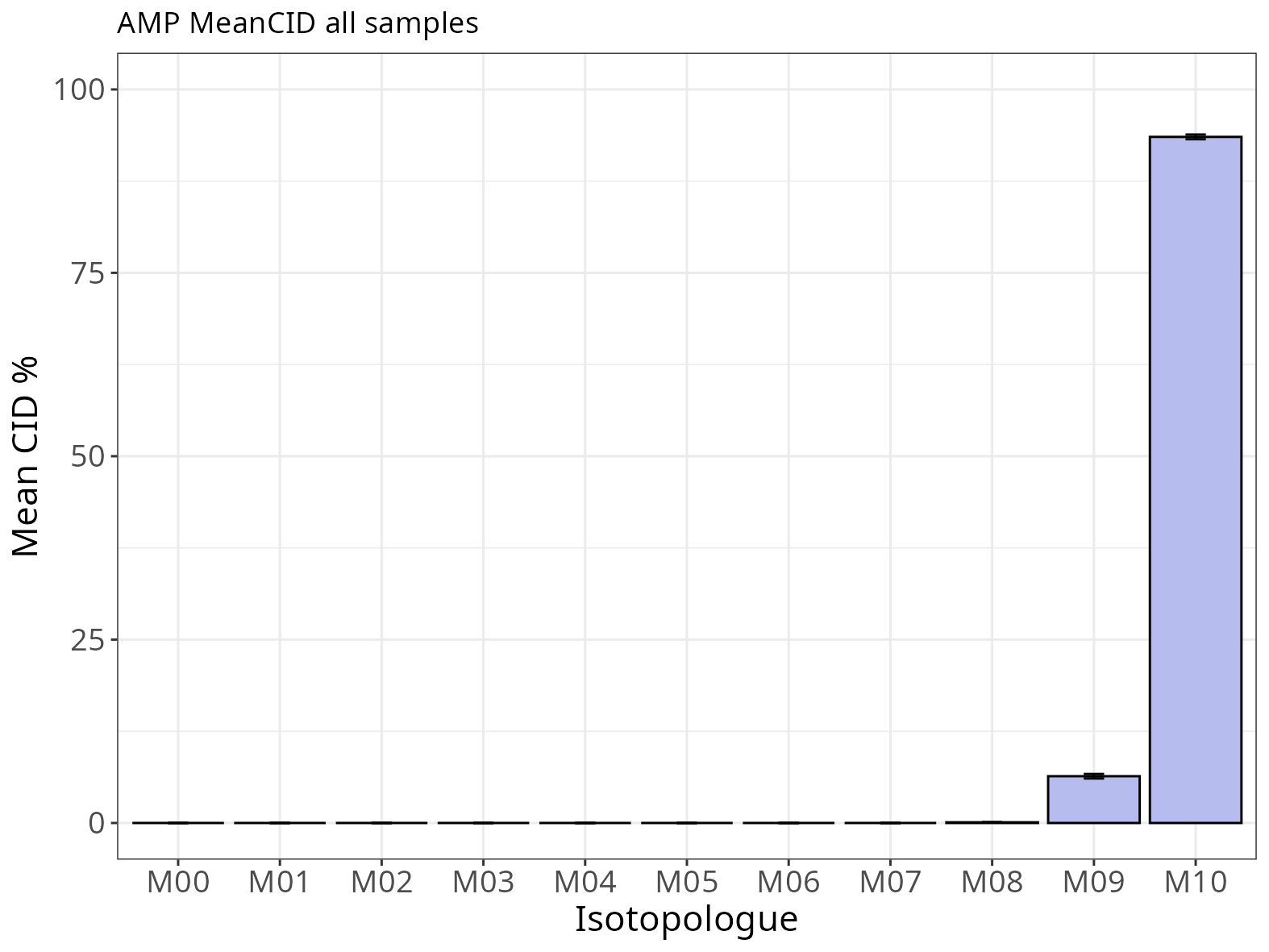

### CID_SN_CTP.png

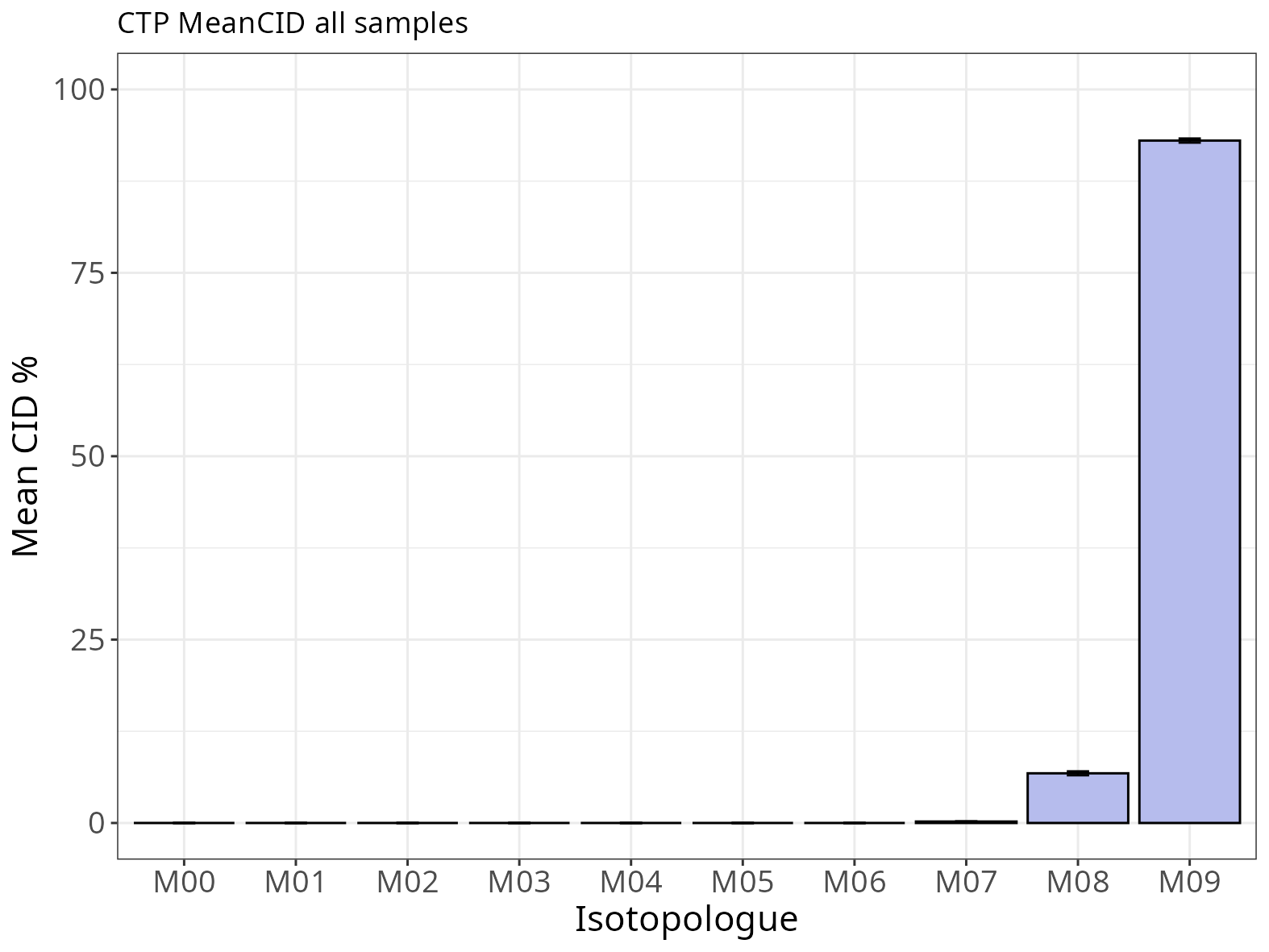

### CID_SN_dADP.png

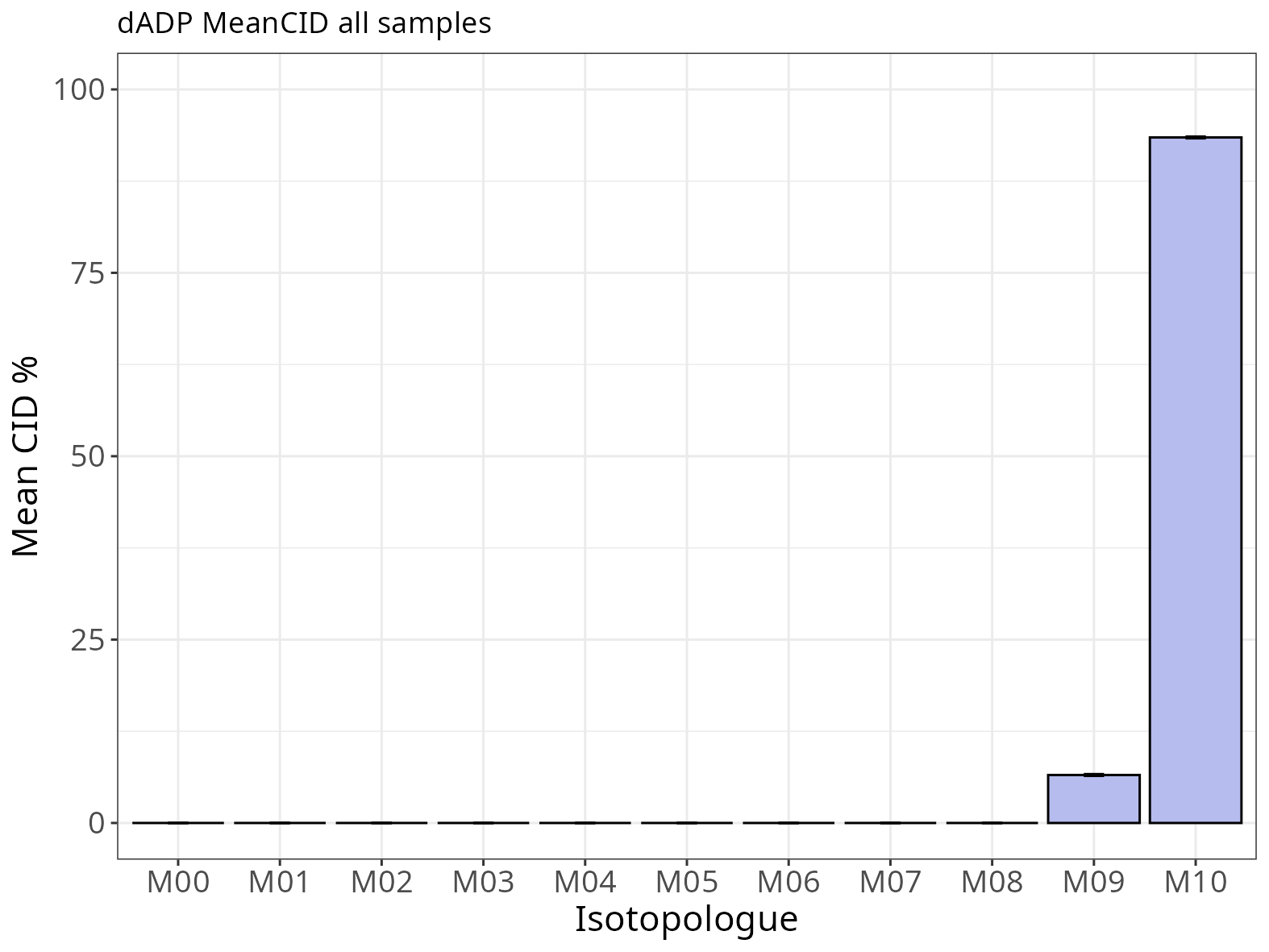

### CID_SN_dAMP.png

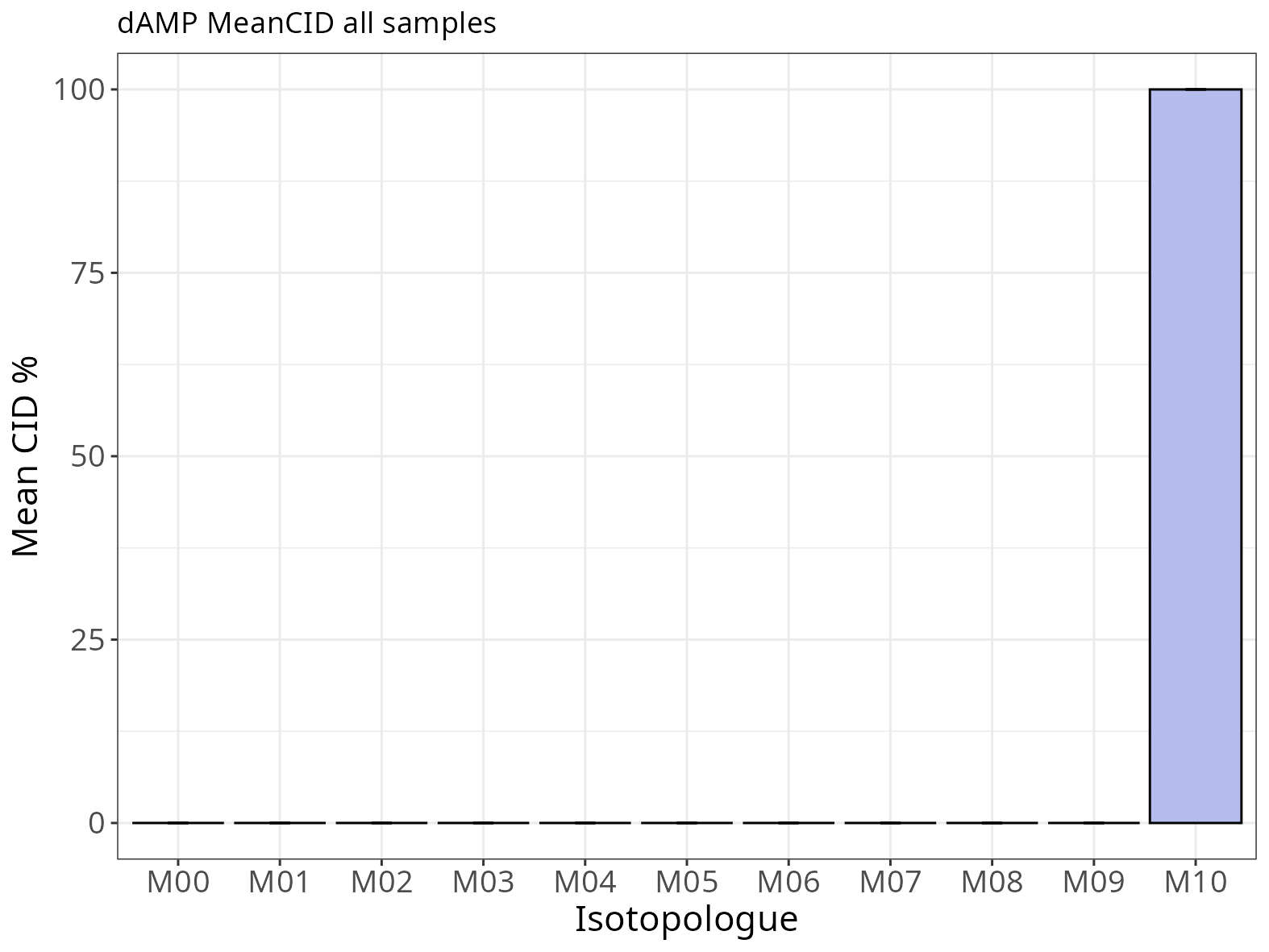

### CID_SN_dCTP.png

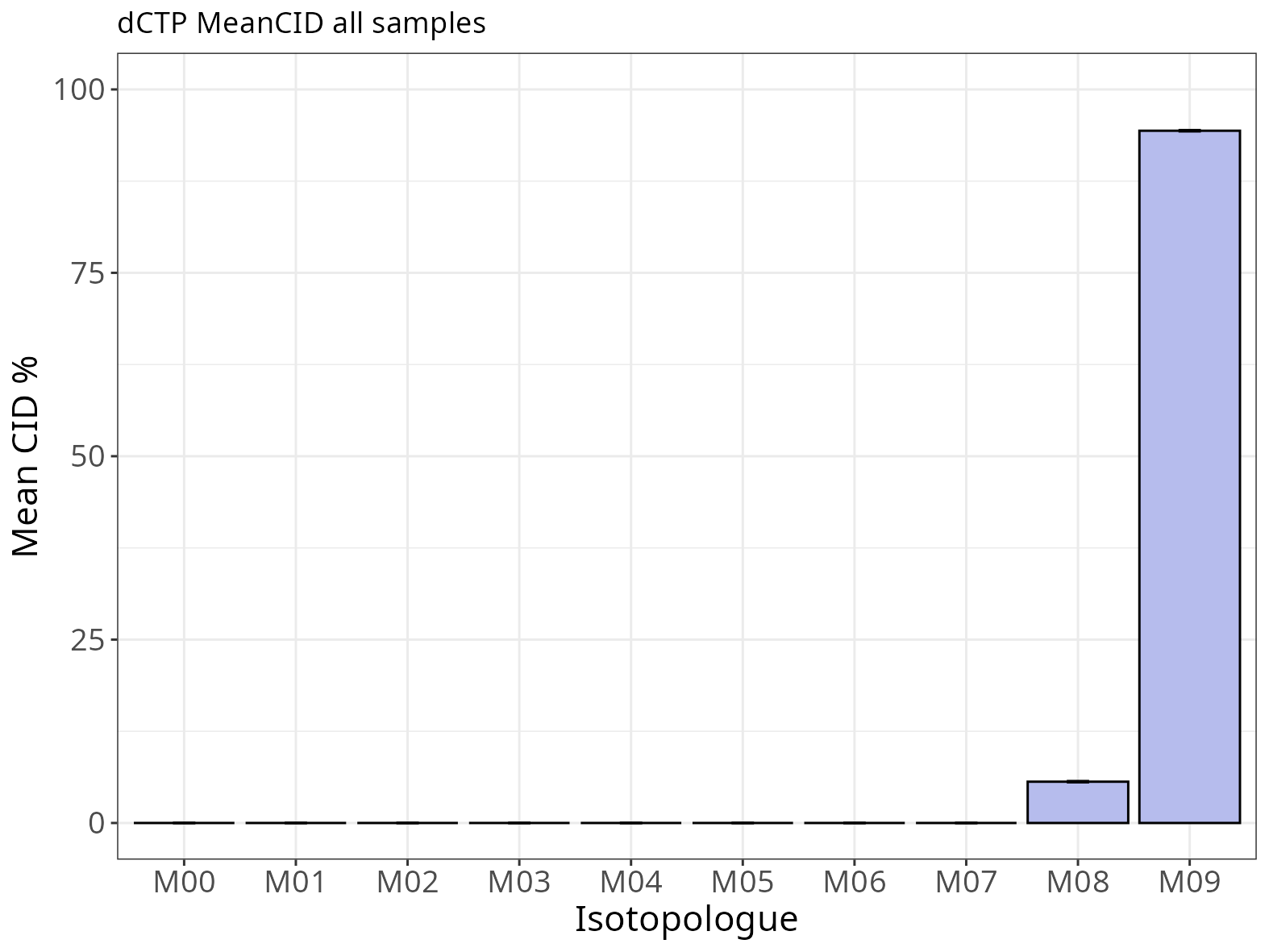

### CID_SN_UDP.png

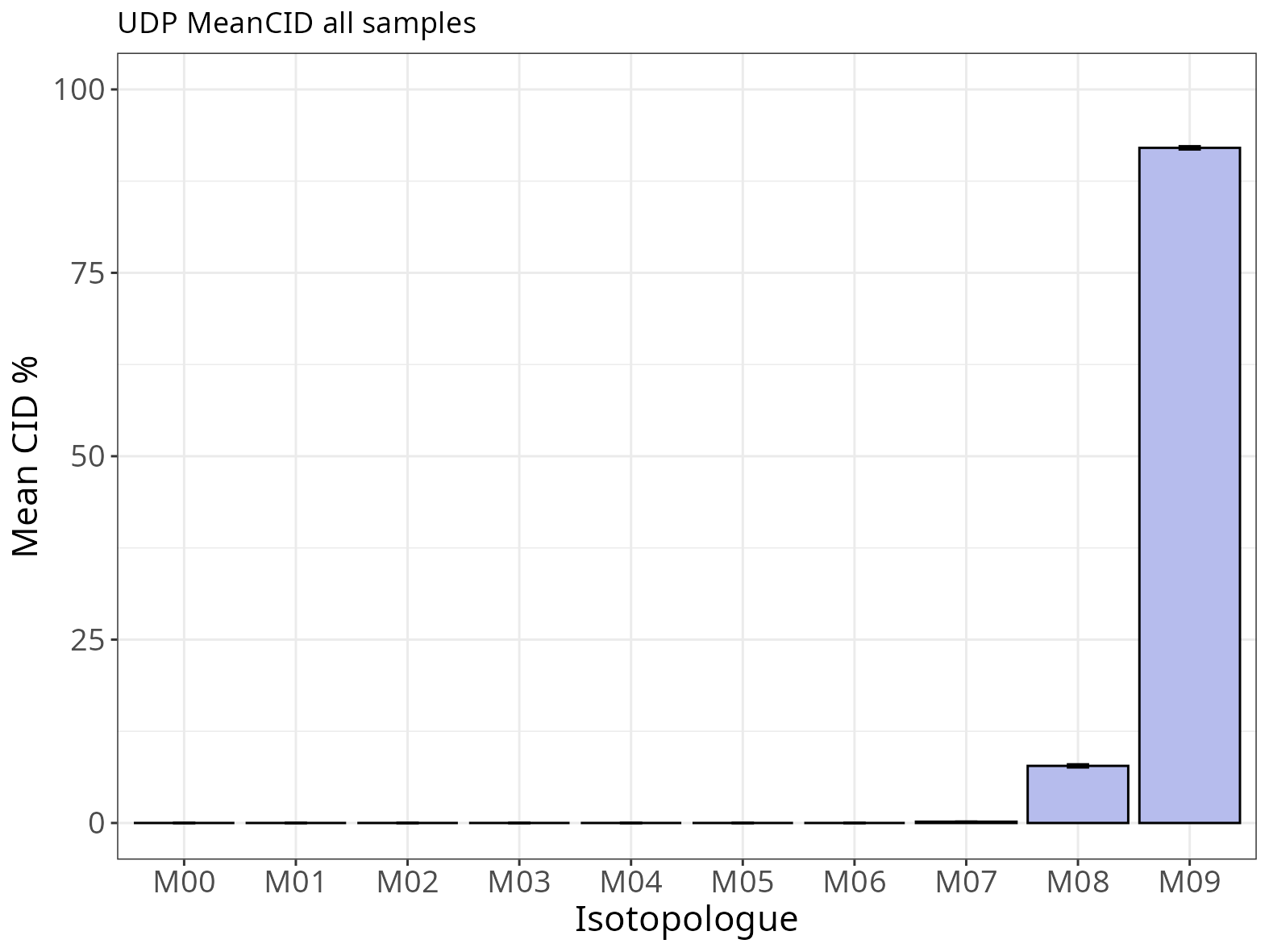

### CID_SN_UTP.png

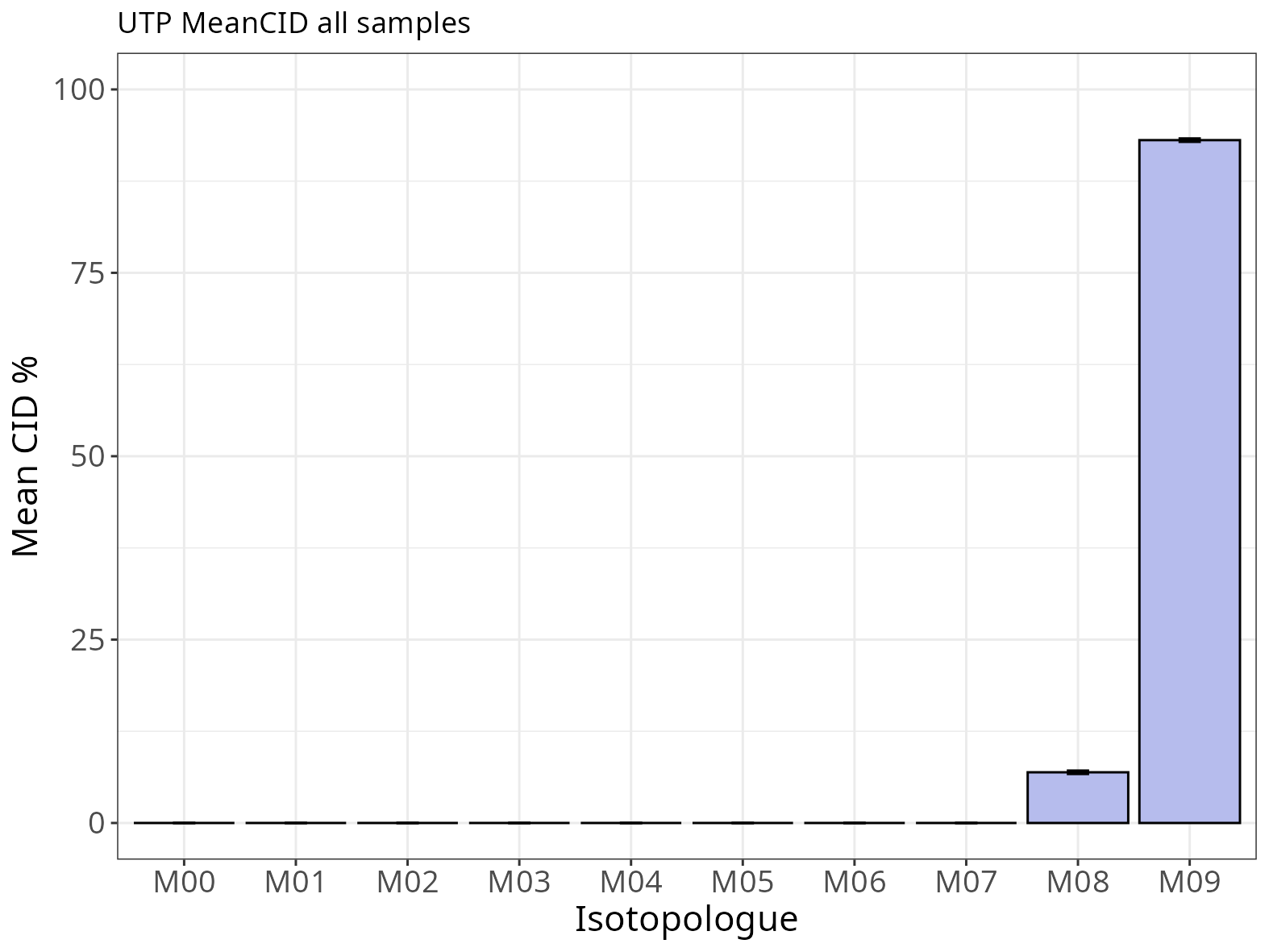
