## Supplementary figures and images for "ISpickR: A Shiny-based tool for characterizing and selecting Isotopically Labelled Internal Standards for mass-spectrometry-driven metabolomic quantification"

### AREA_MEP_MVA.png

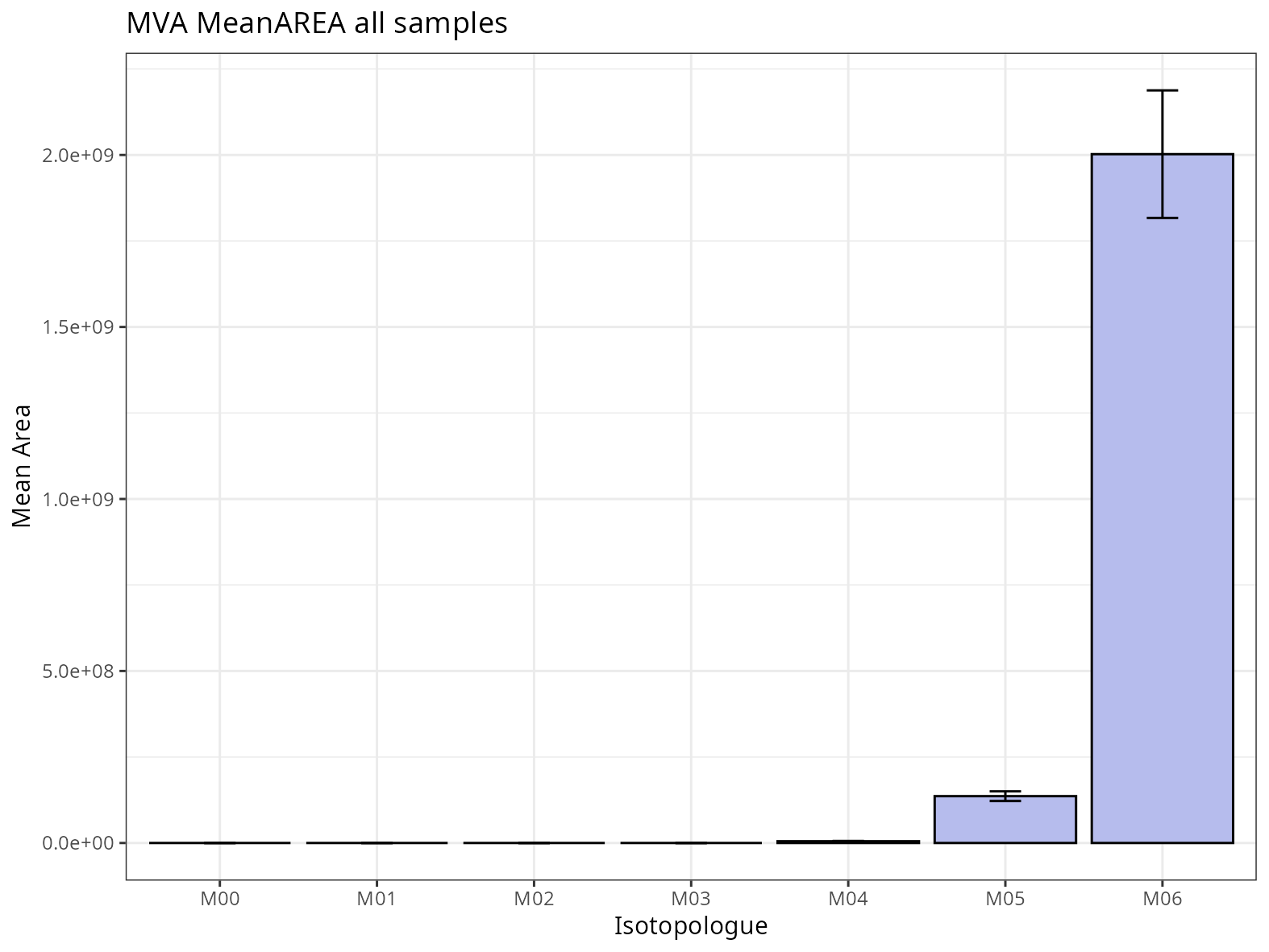

### AREA_Others_Ketoleucine.png

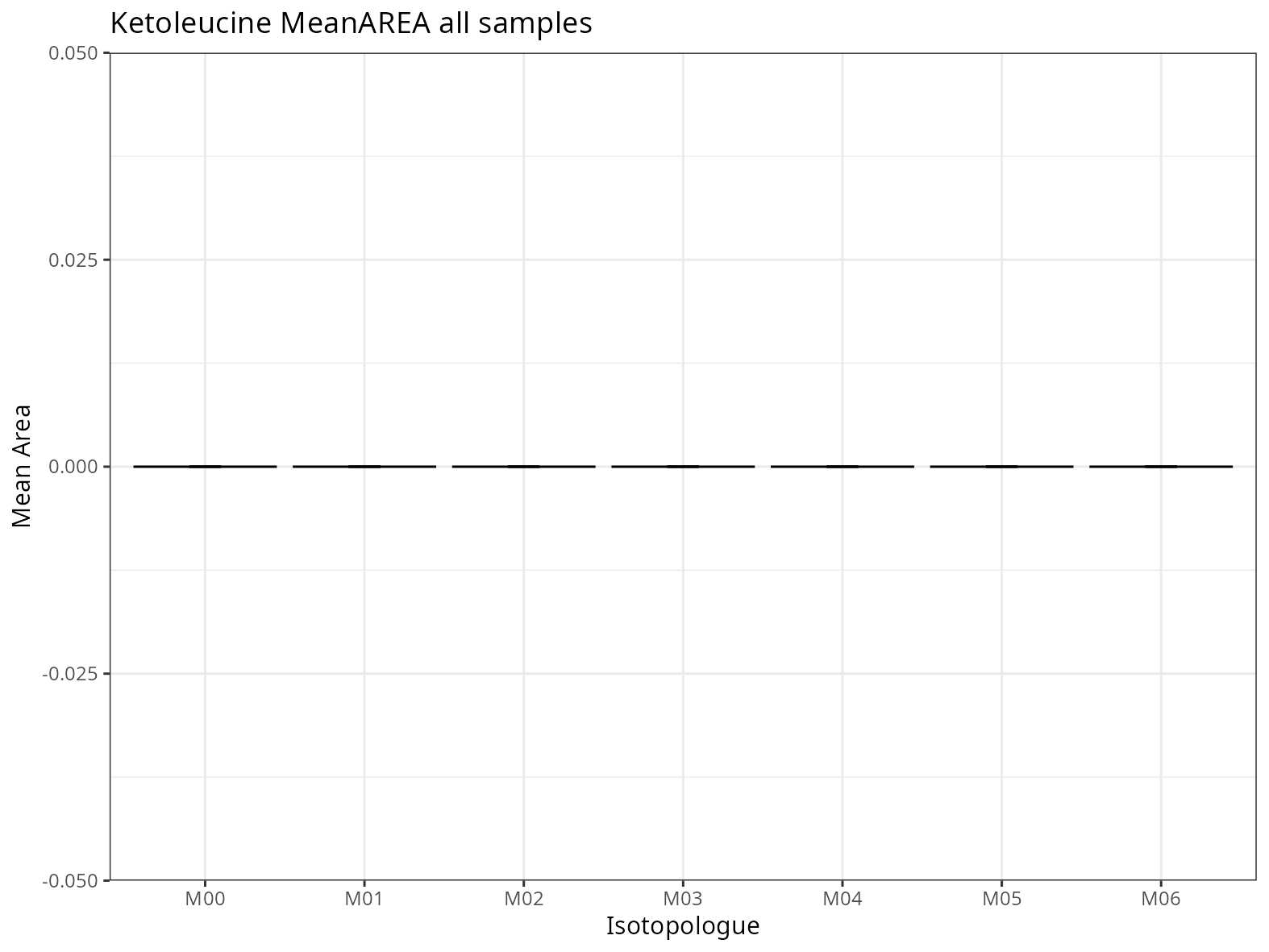

### AREA_Others_Ribose.png

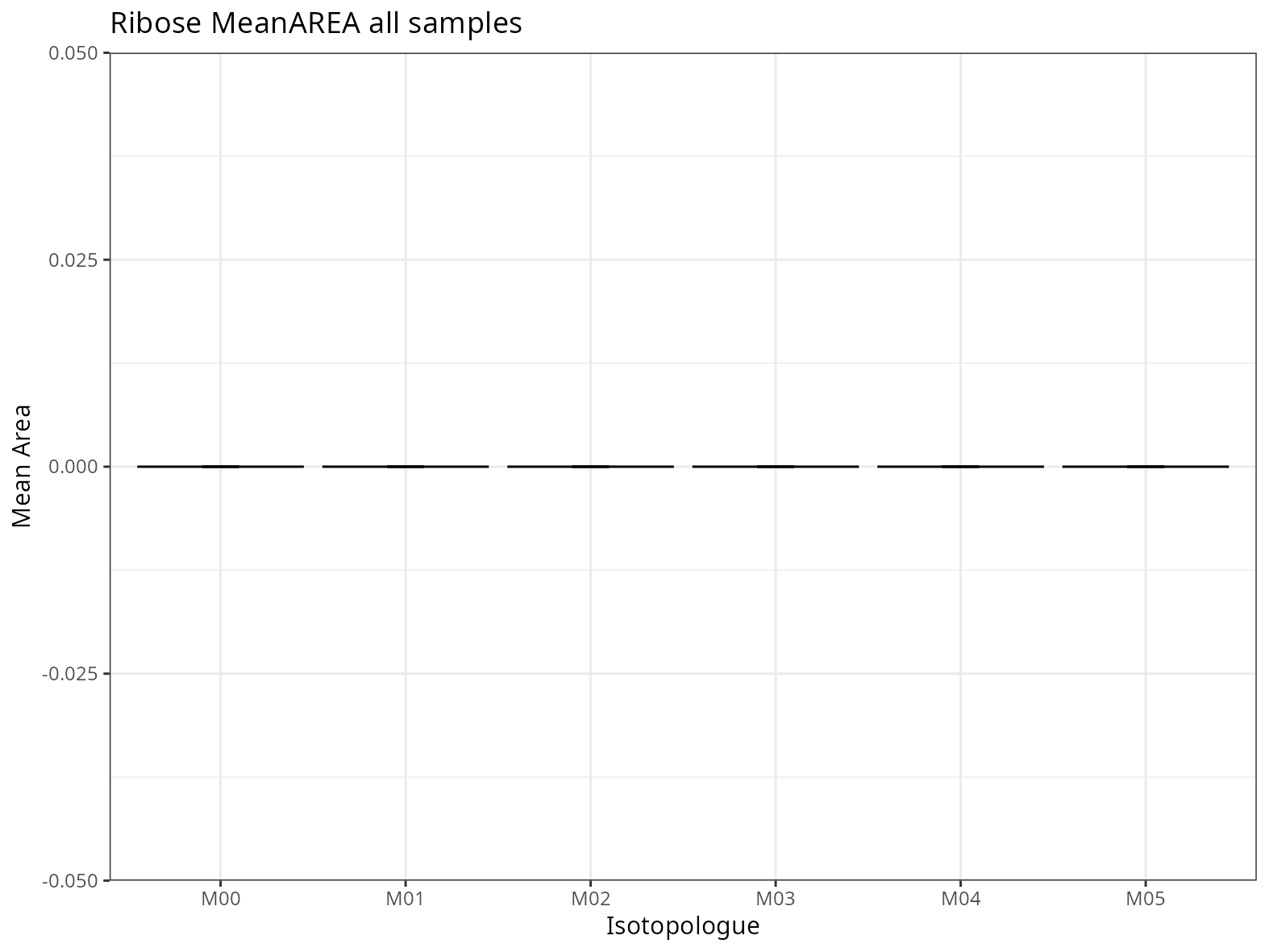

### AREA_SAO_AcetoAc.png

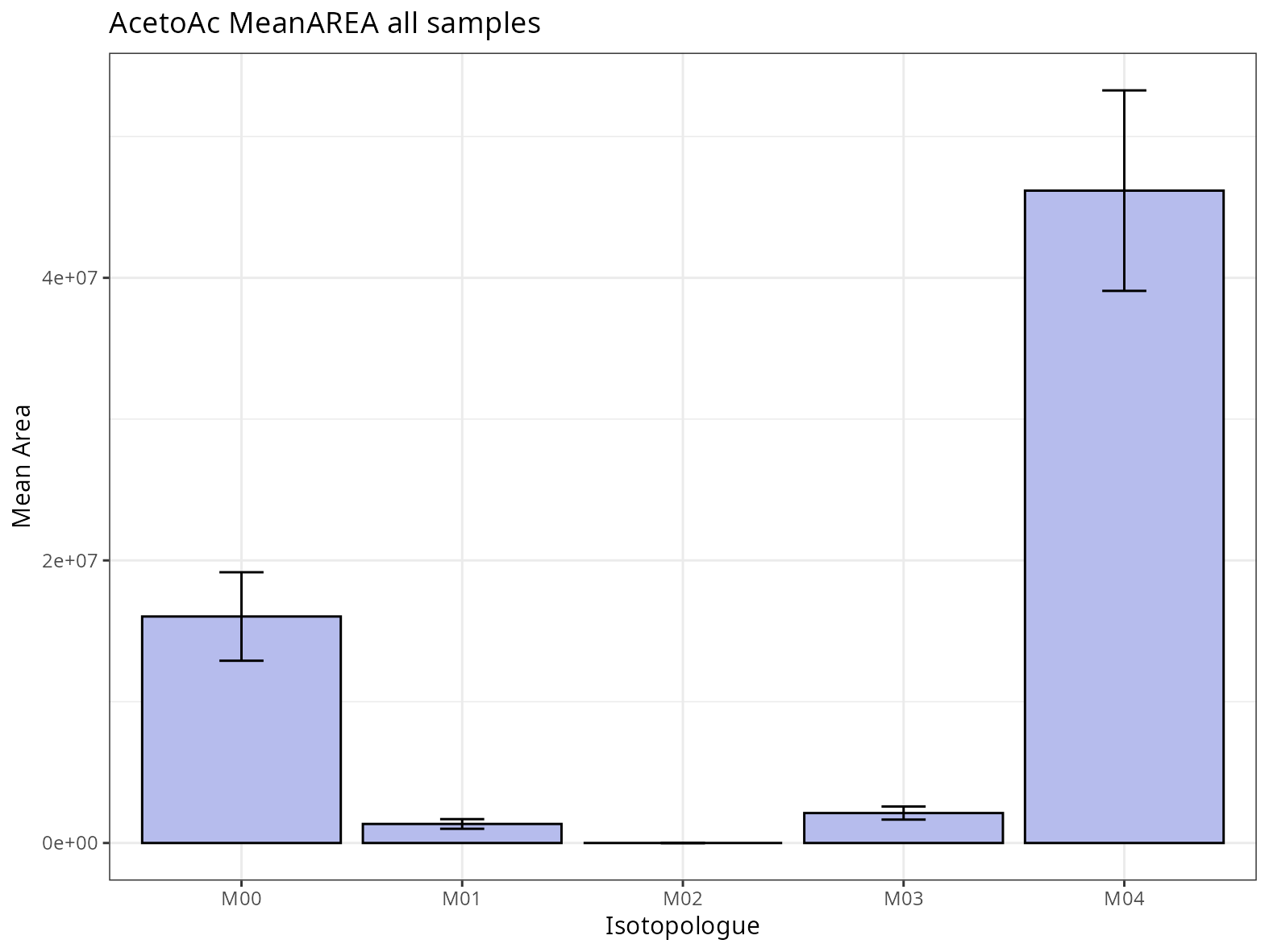

### AREA_SAO_Adipate.png

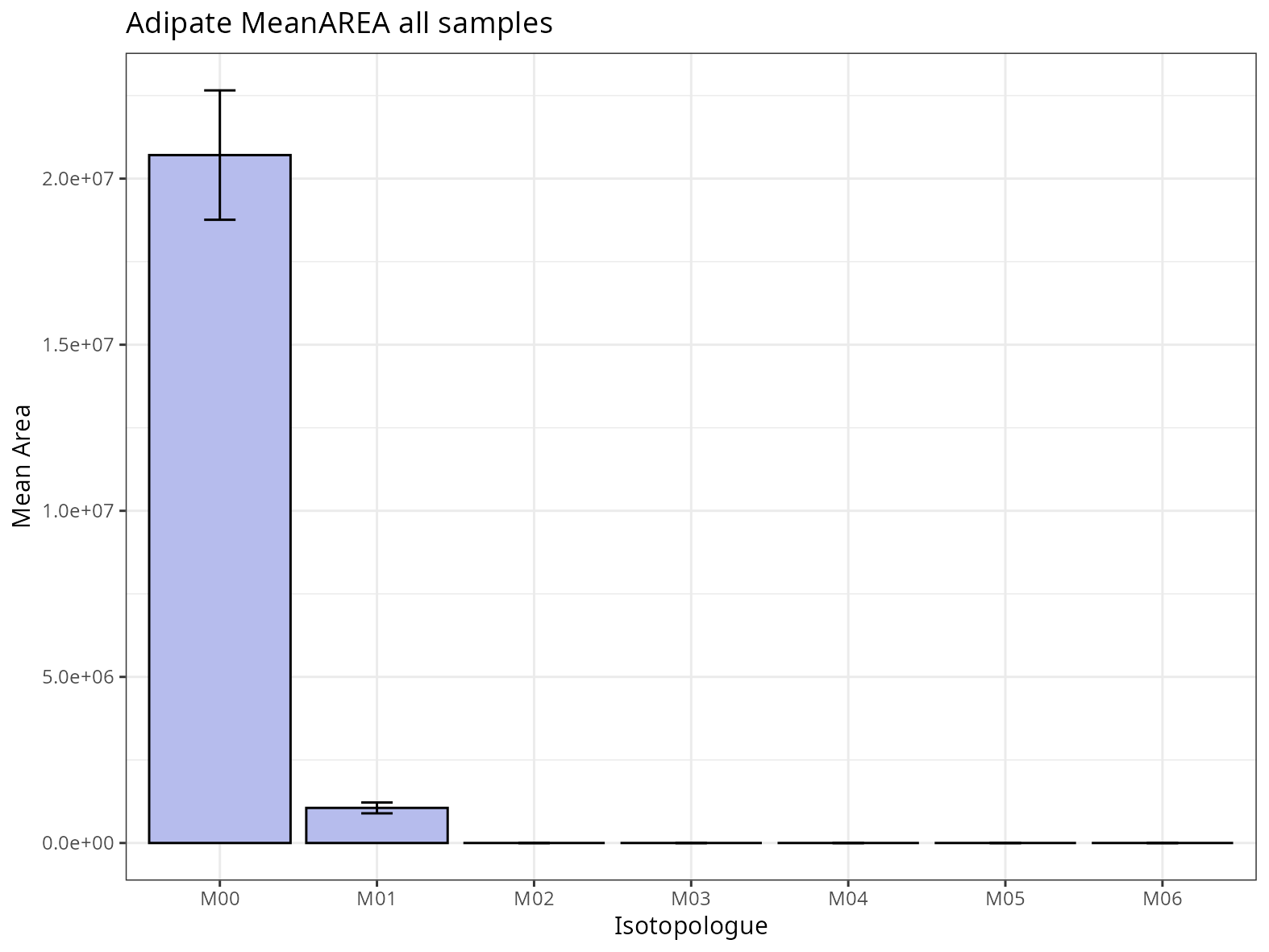

### AREA_SAO_aKG.png

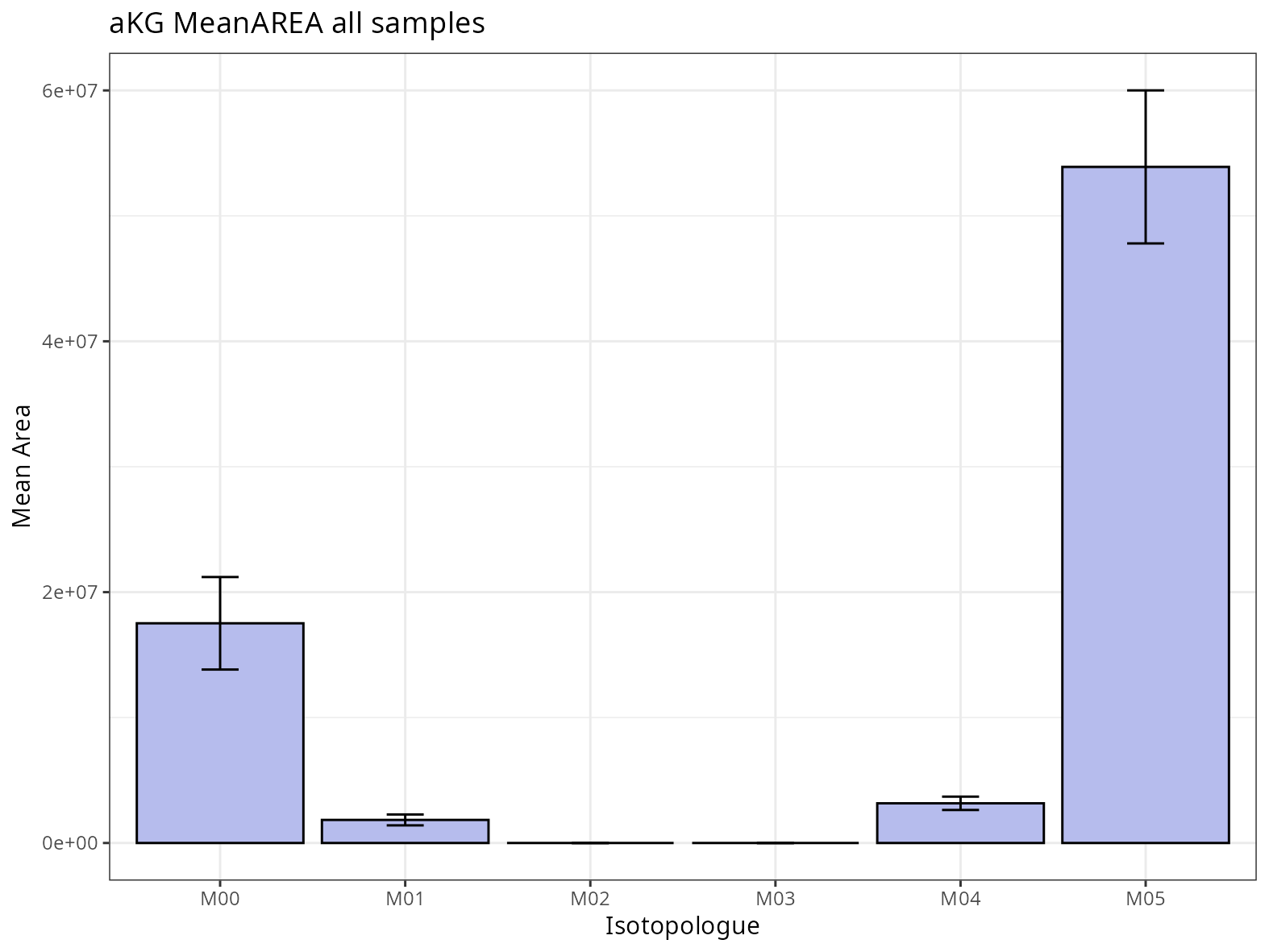

### AREA_SAO_Benzoate.png

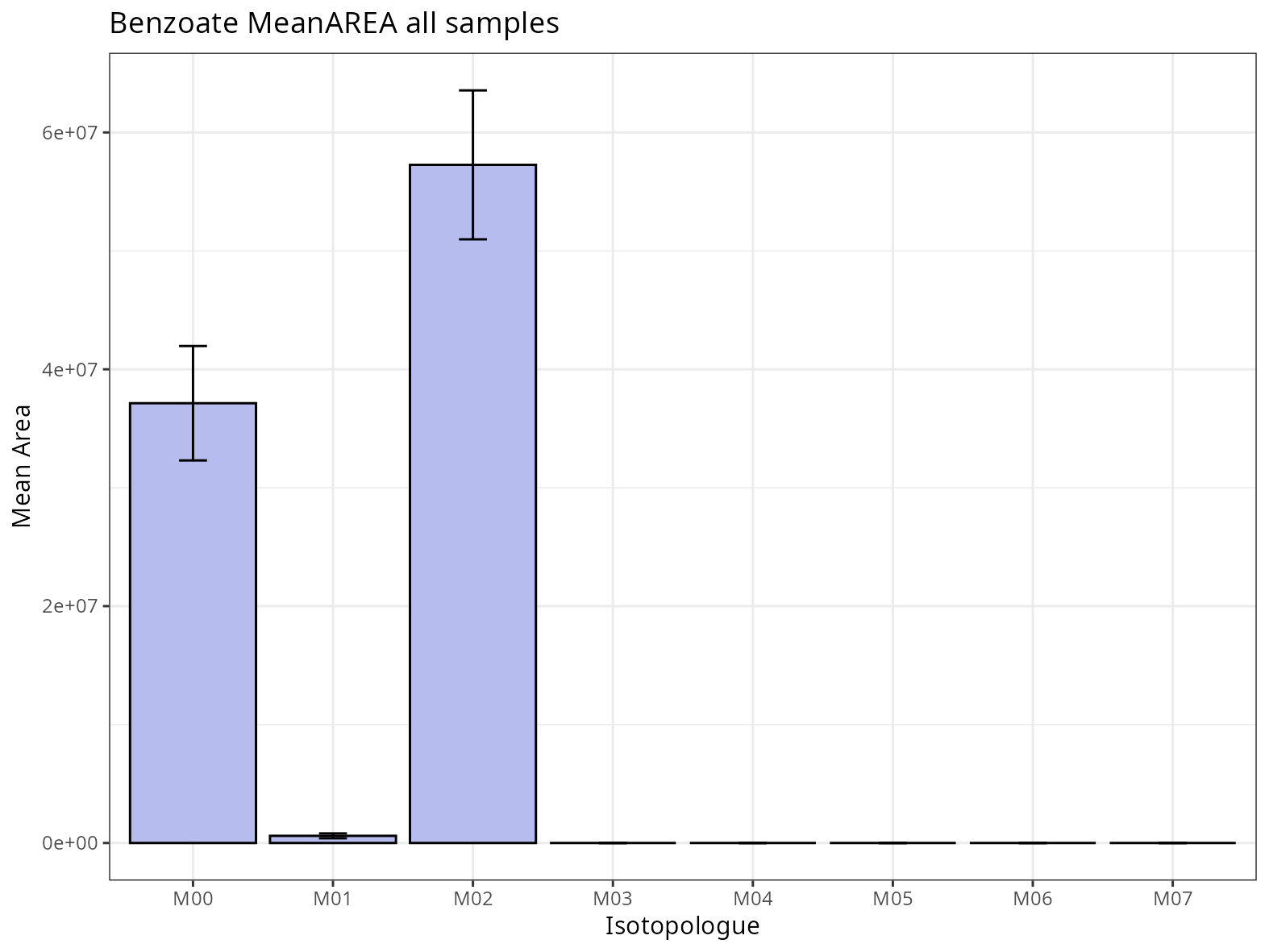

### AREA_SAO_CisAco.png

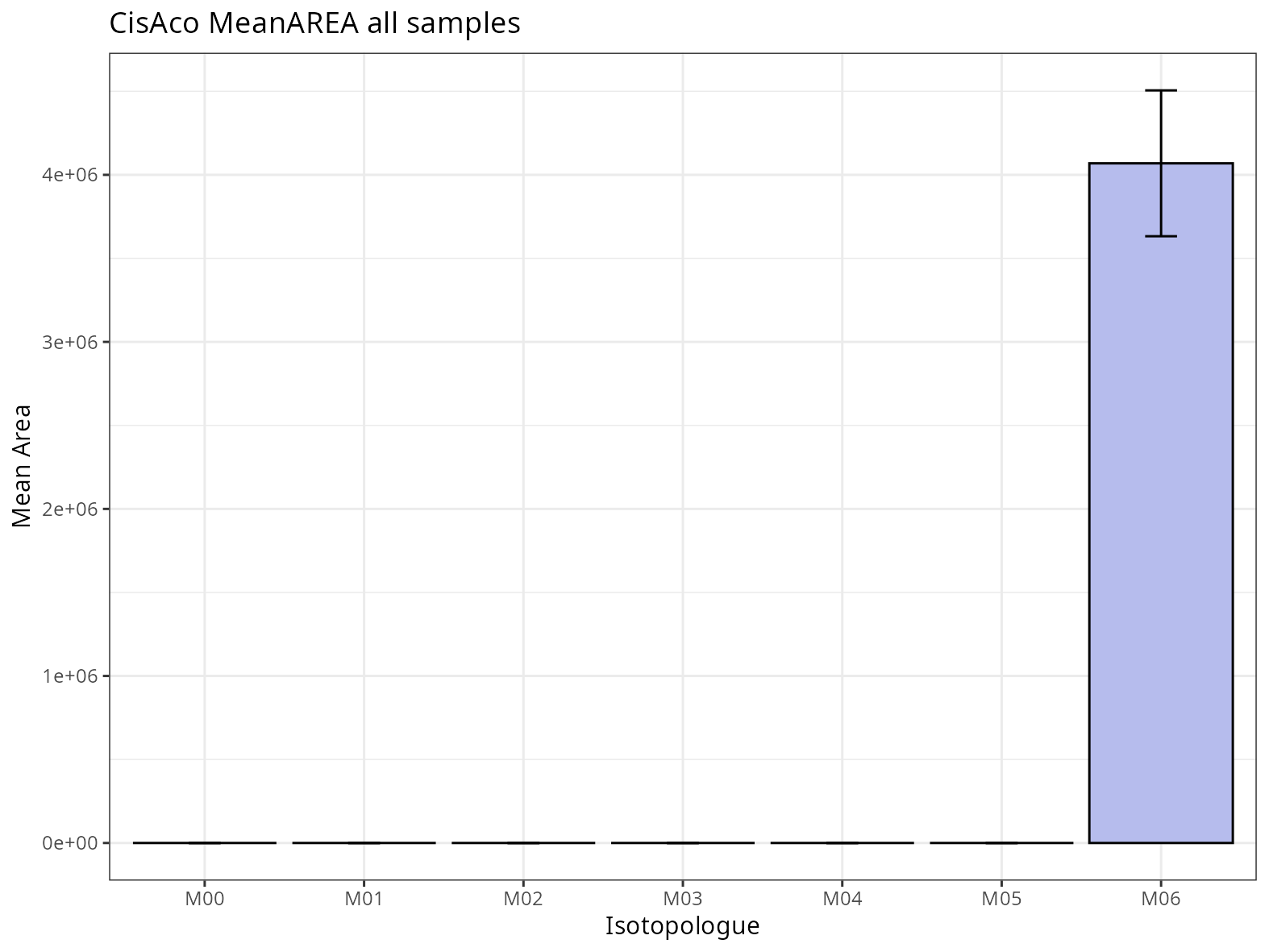

### AREA_SAO_CitIsocit.png

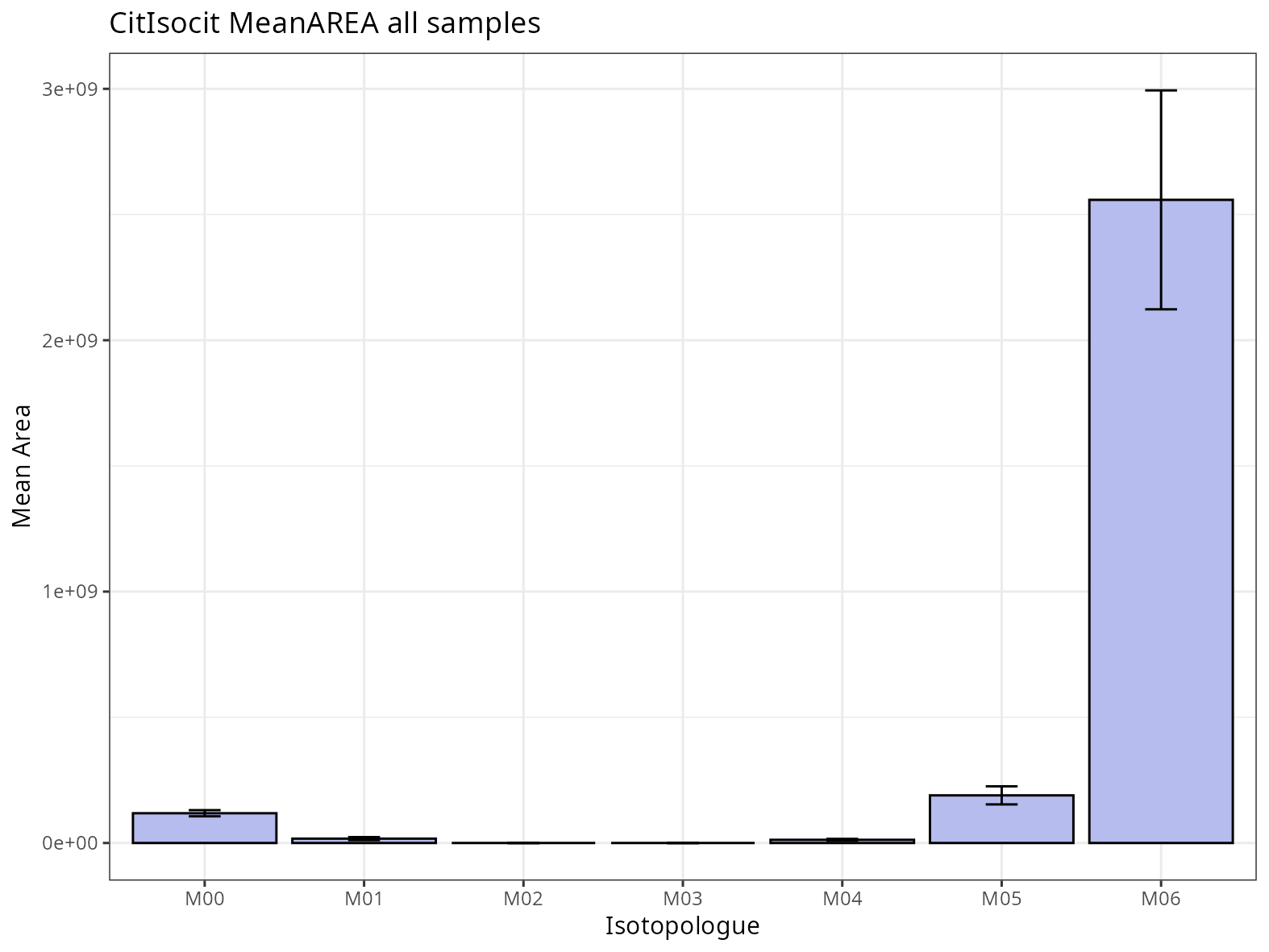

### AREA_SAO_Citrate.png

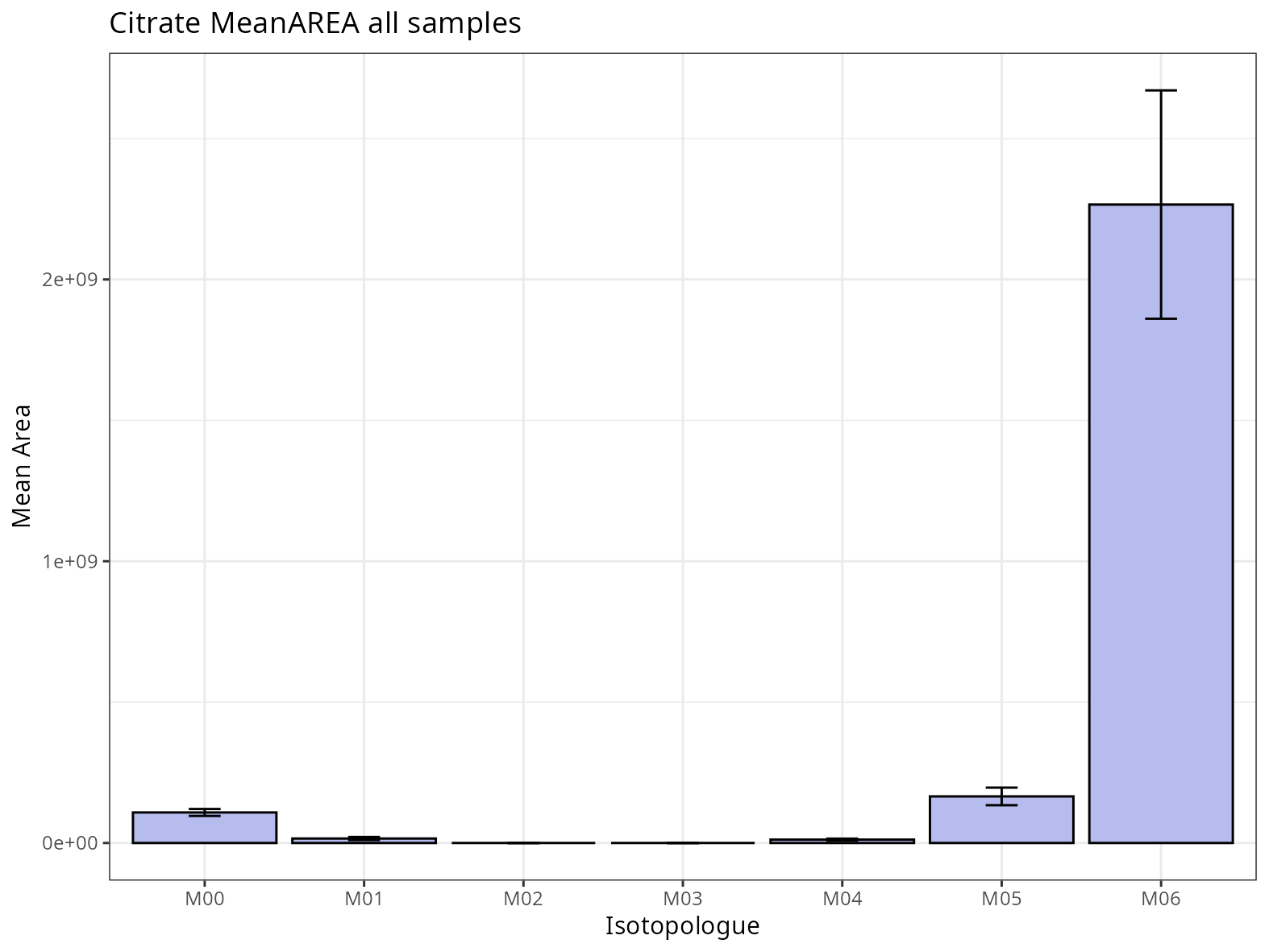

### AREA_SAO_Fumarate.png

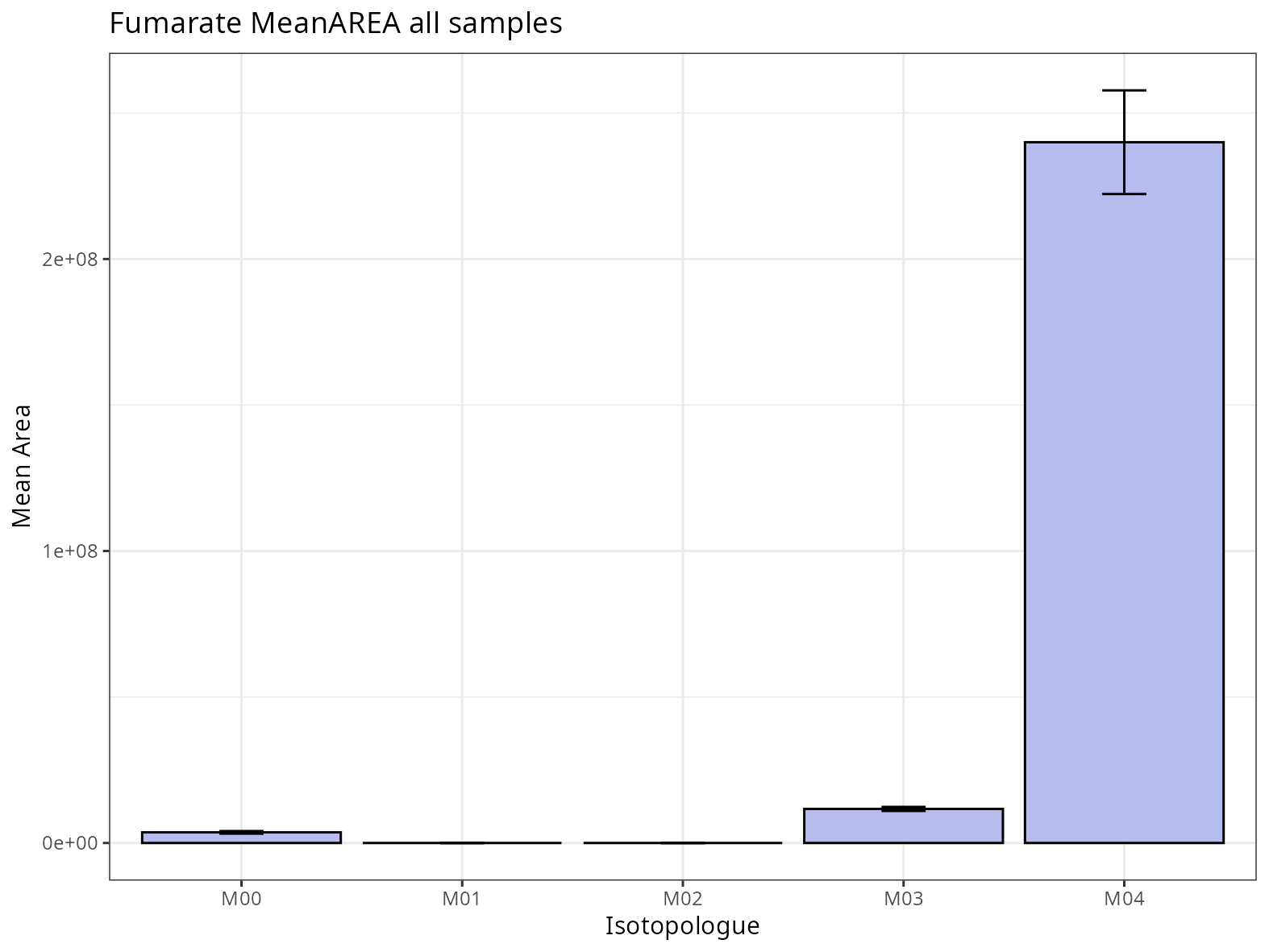

### AREA_SAO_Isocit.png

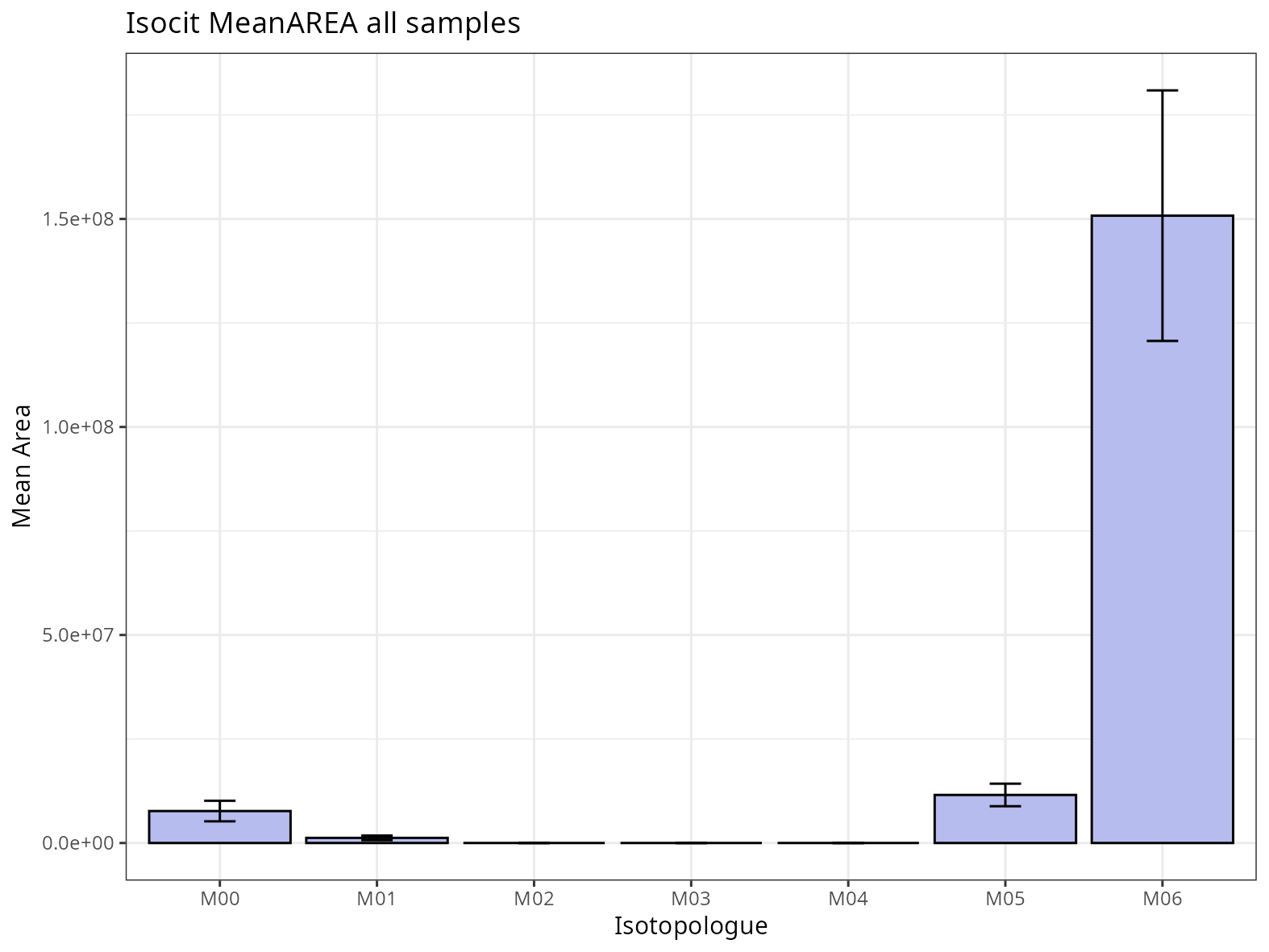

### AREA_SAO_Lactate.png

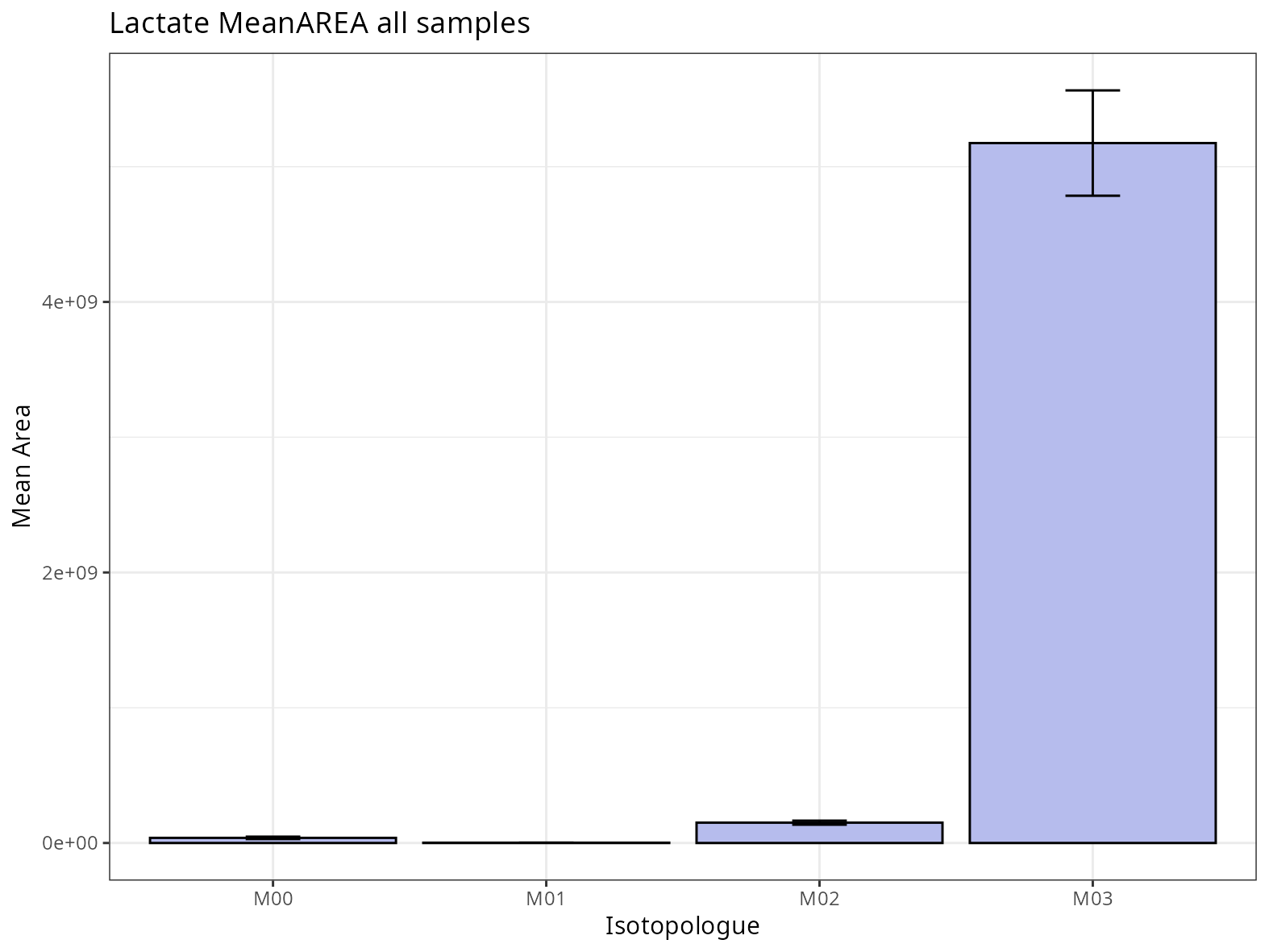

### AREA_SAO_Malate.png

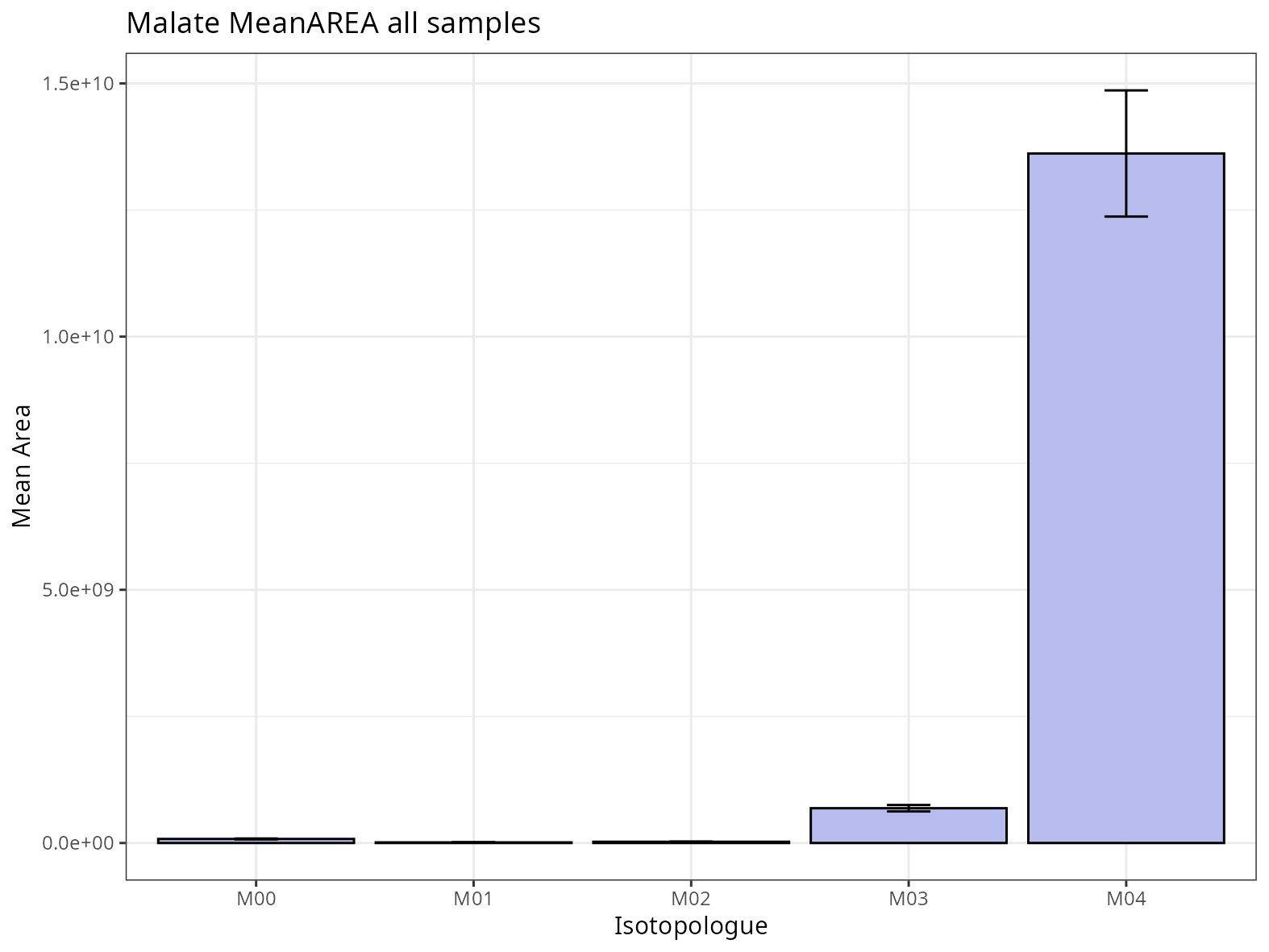

### AREA_SAO_Maleate.png

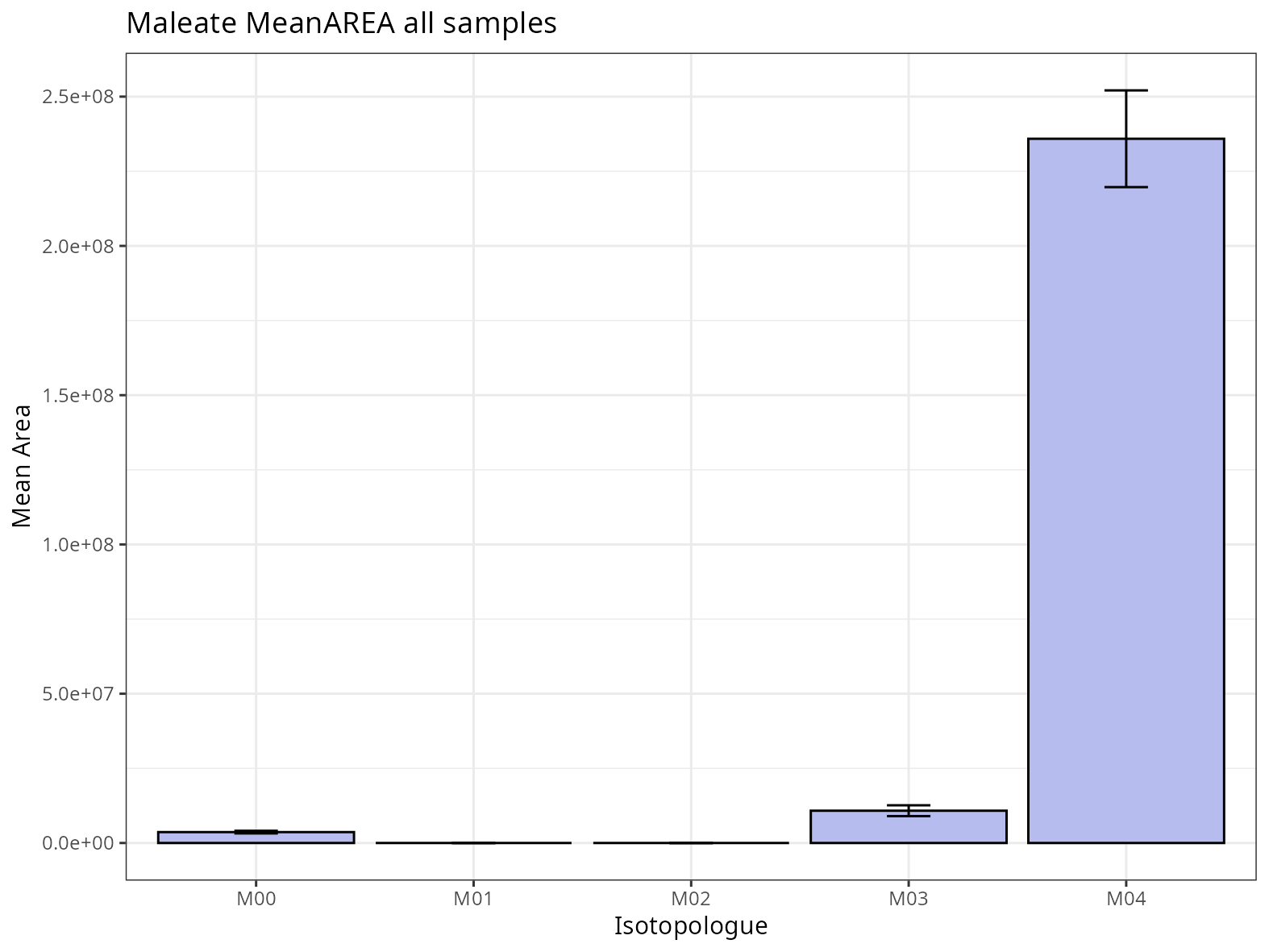

### AREA_SAO_Orotate.png

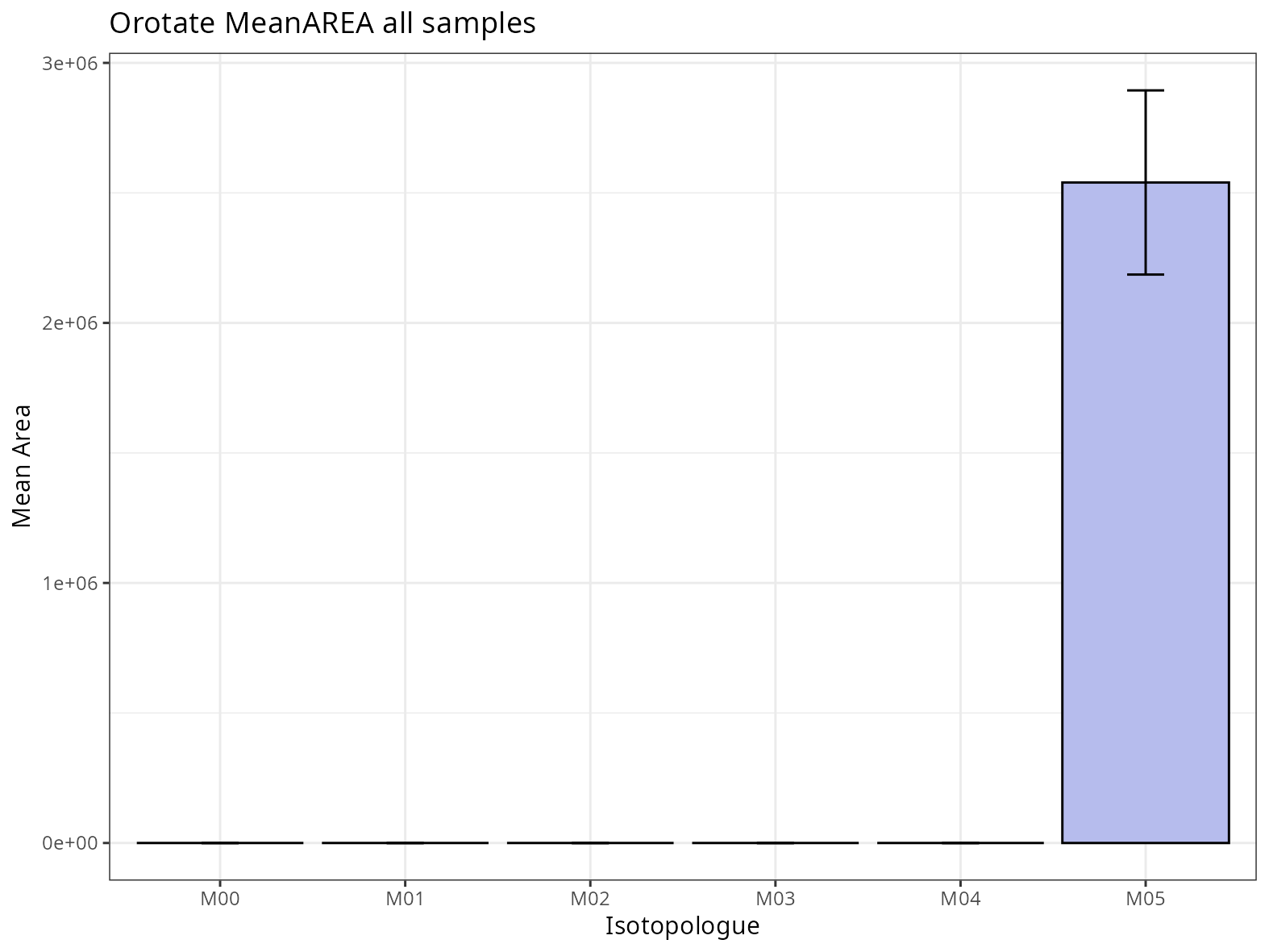

### AREA_SAO_Pyruvate.png

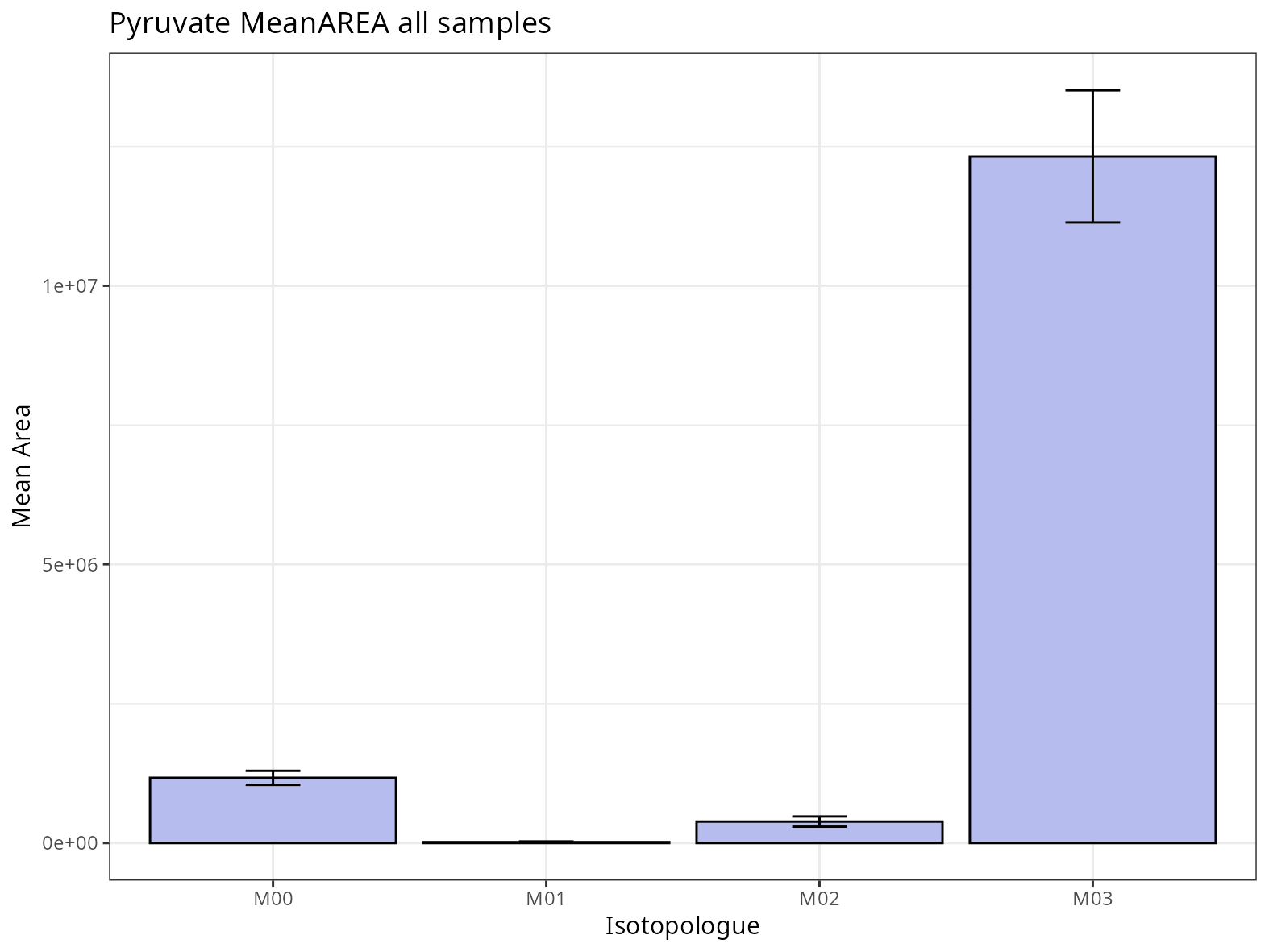

### AREA_SAO_Quinate.png

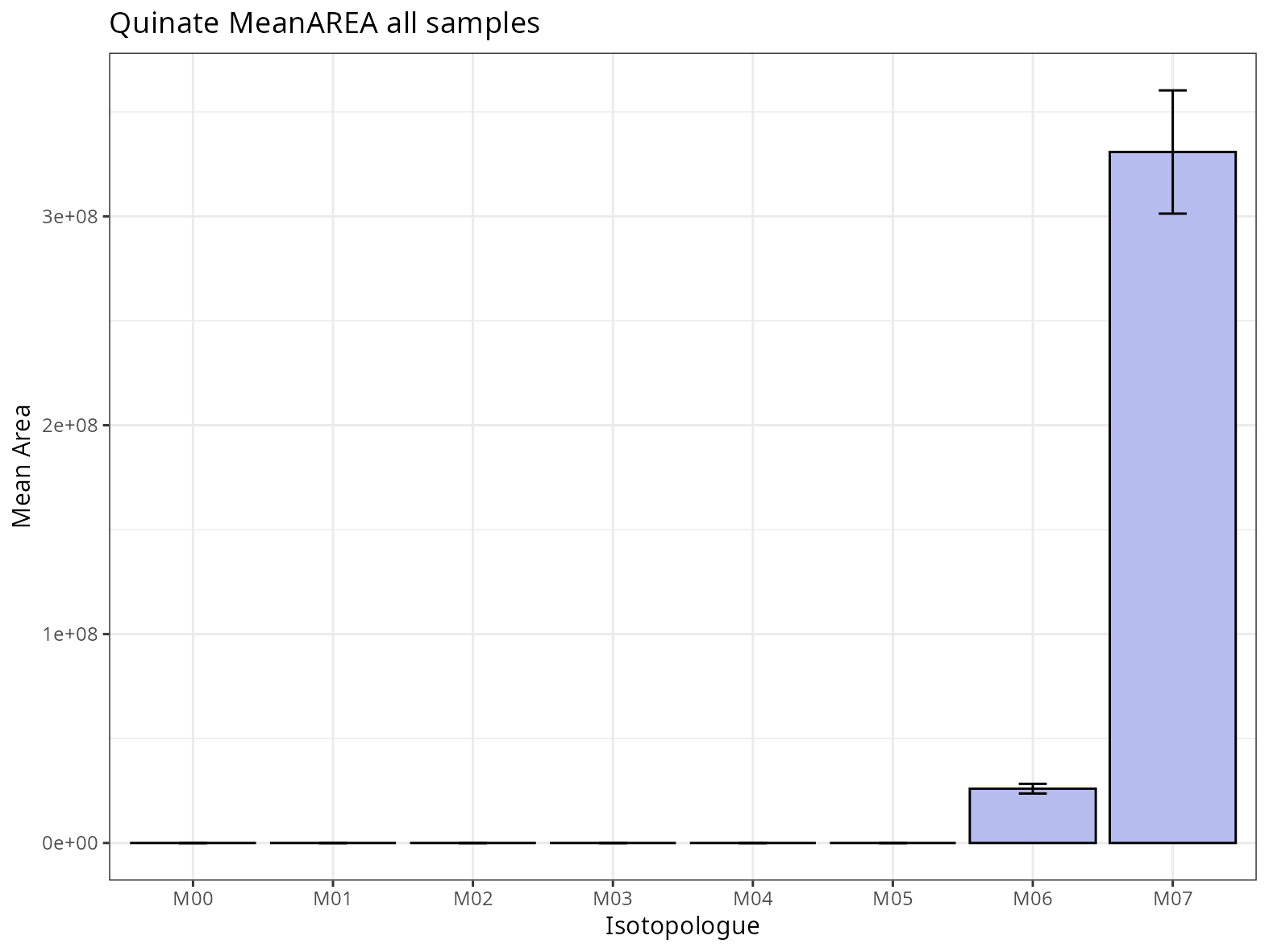

### AREA_SAO_Shikimate.png

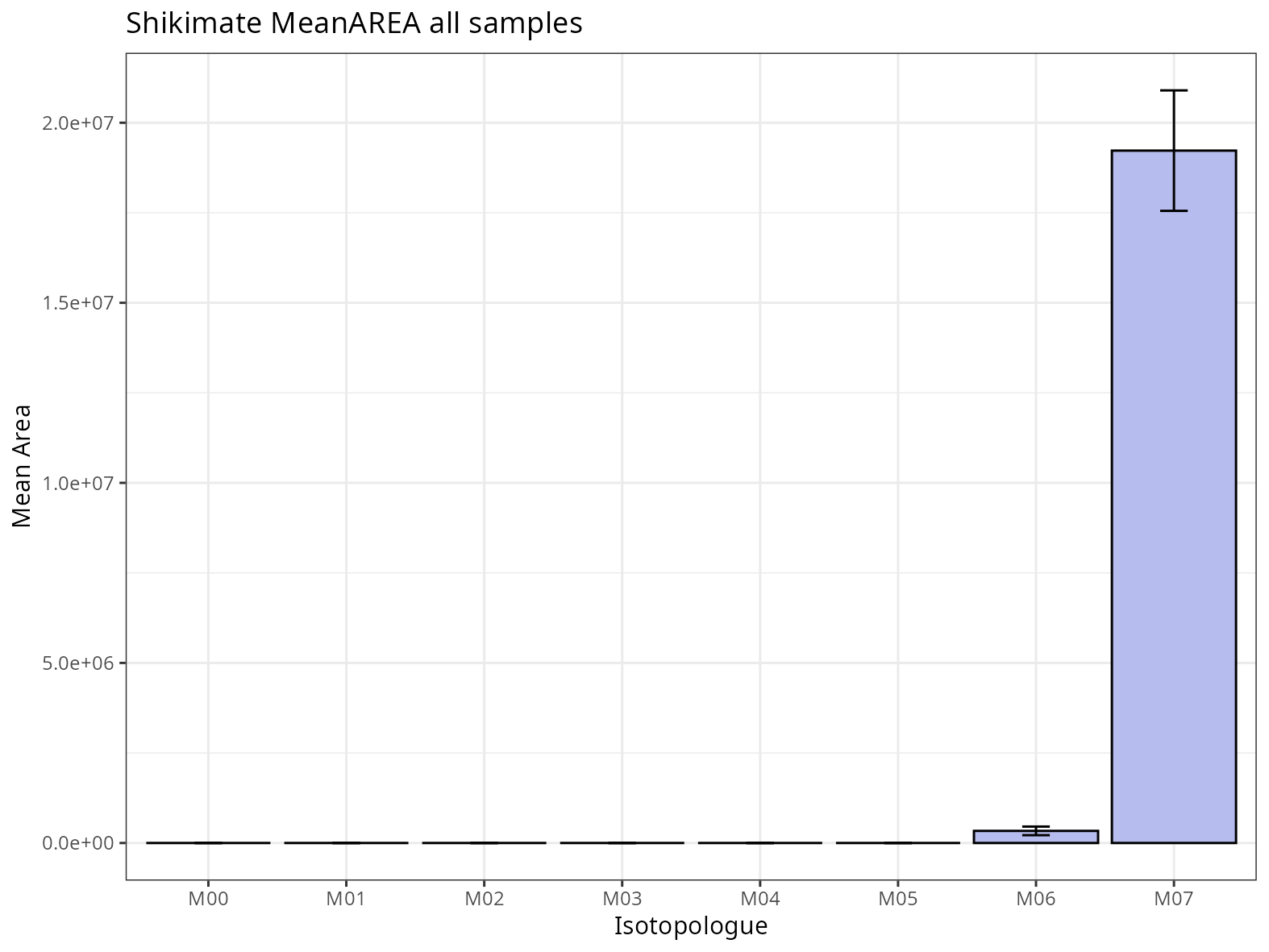

### AREA_SAO_Succ.png

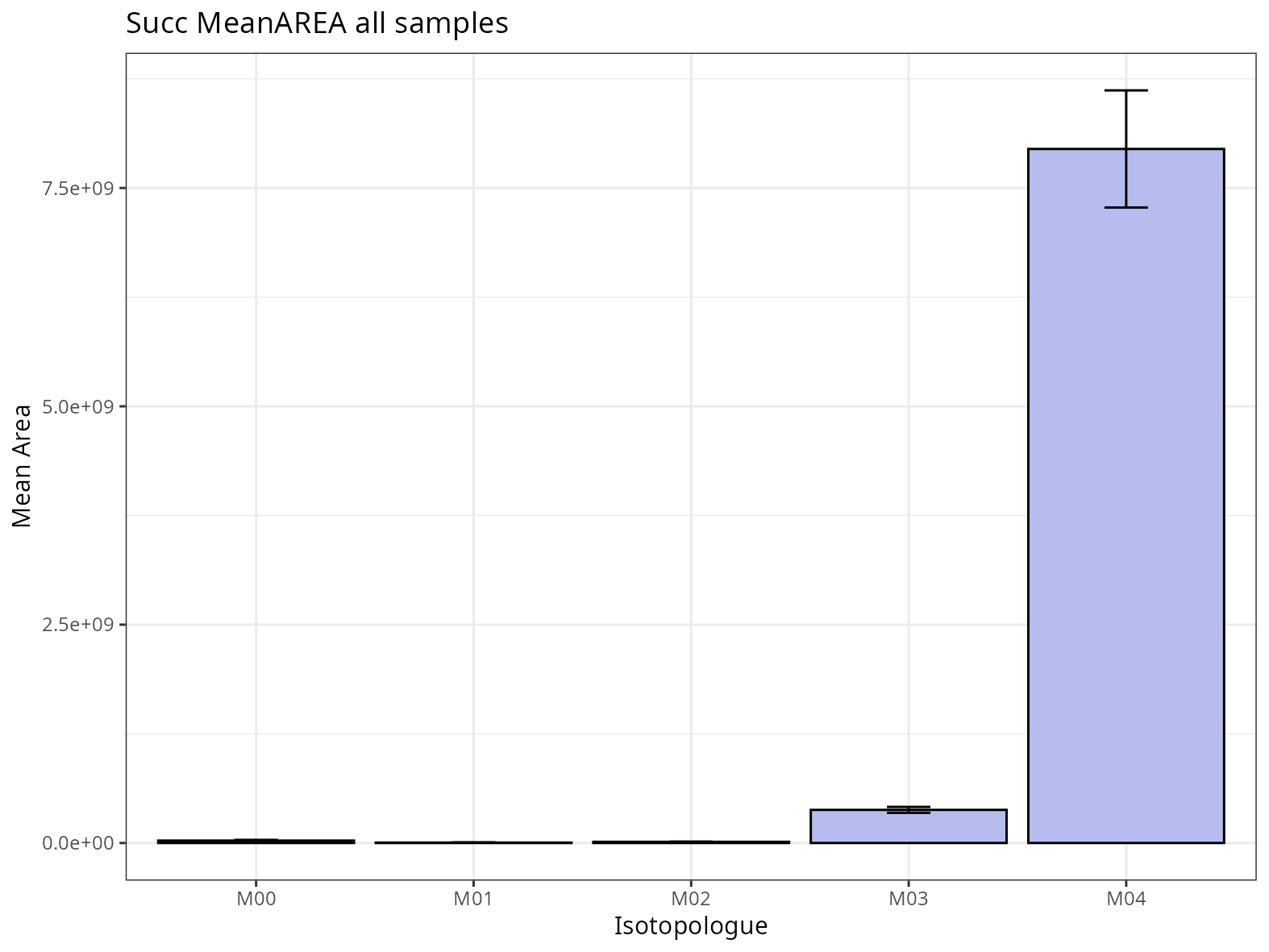

### AREA_SAO_Tartarate.png

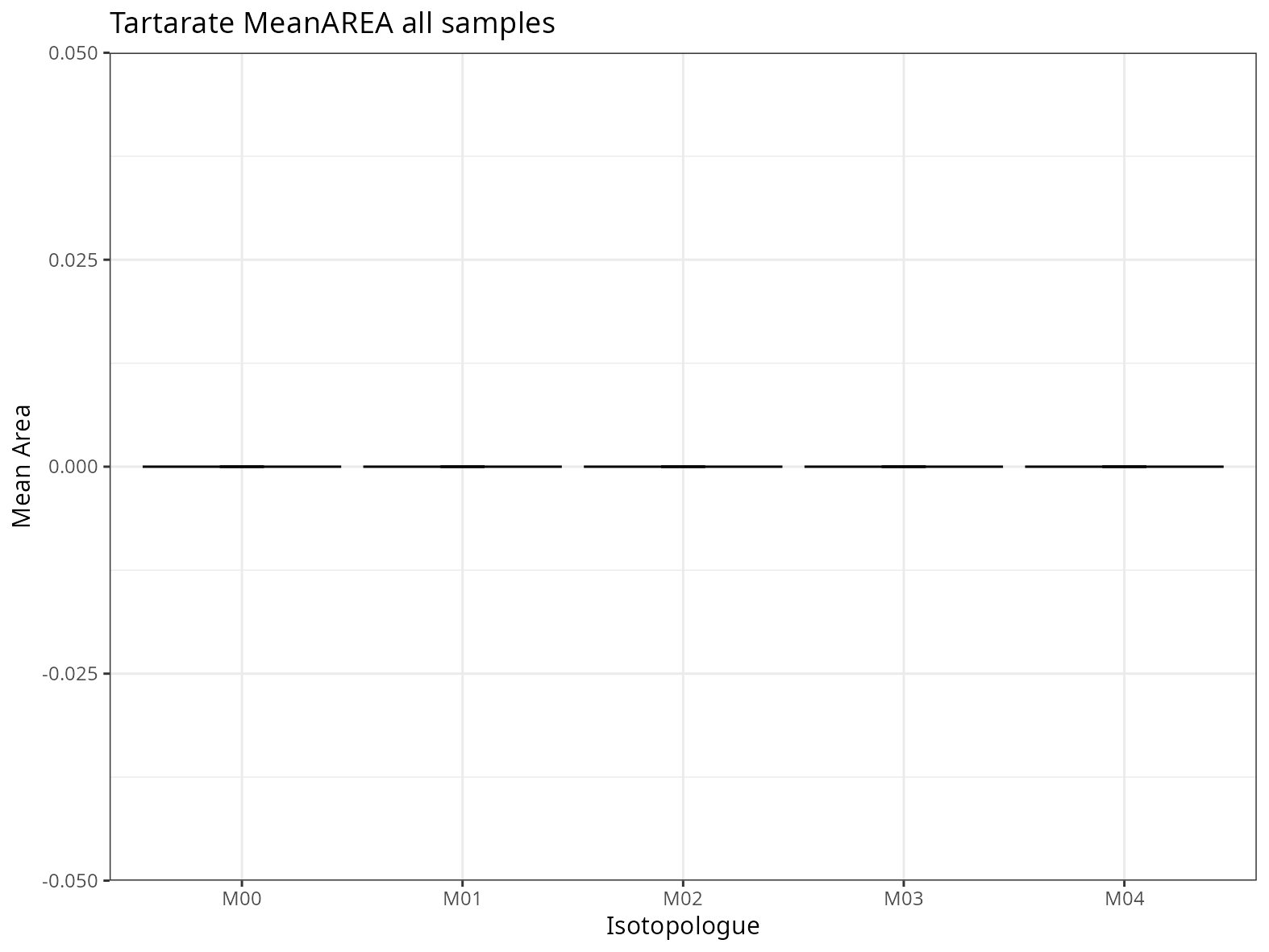

### AREA_SCP_2PG_3PG.png

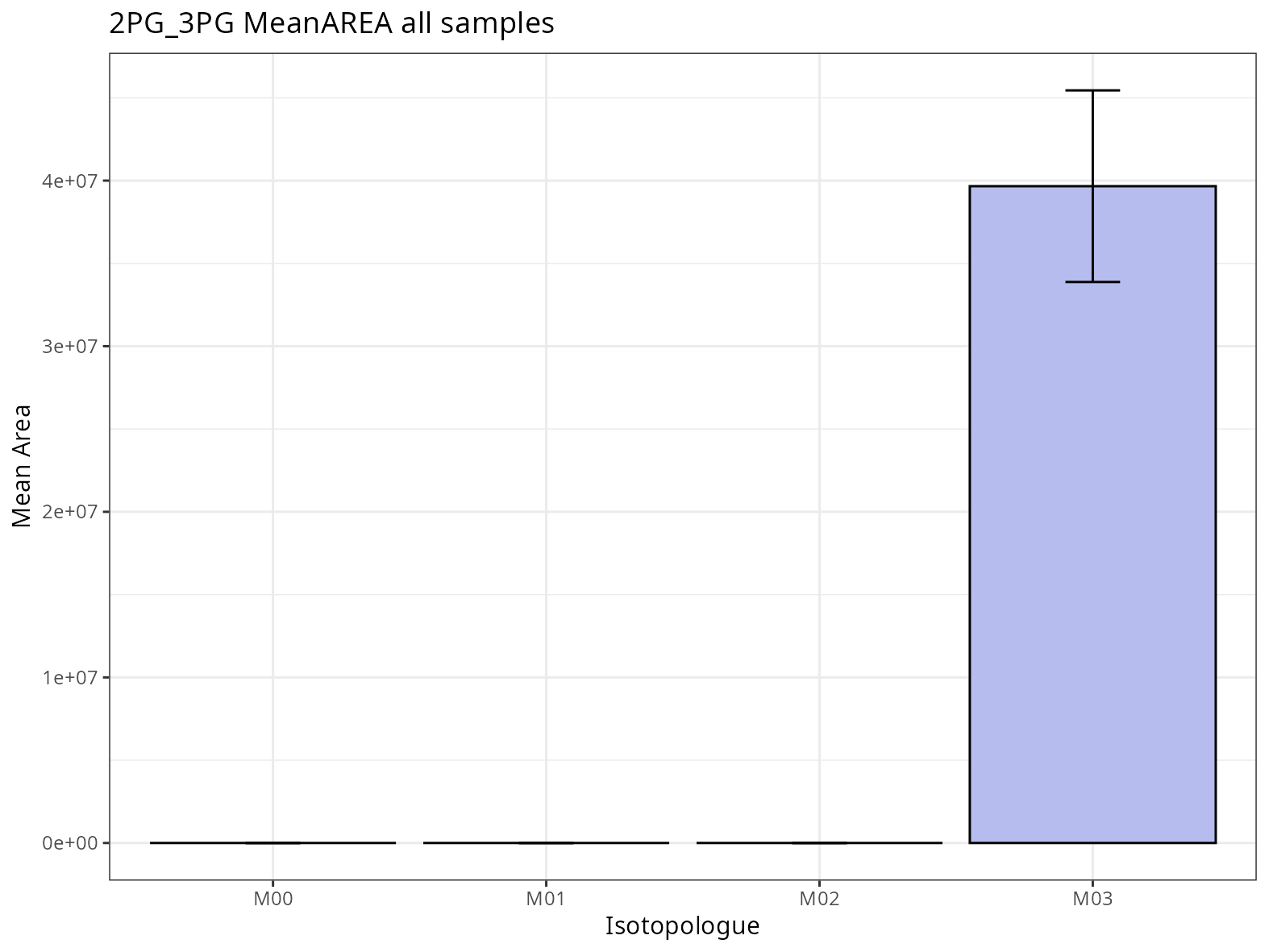

### AREA_SCP_6PG.png

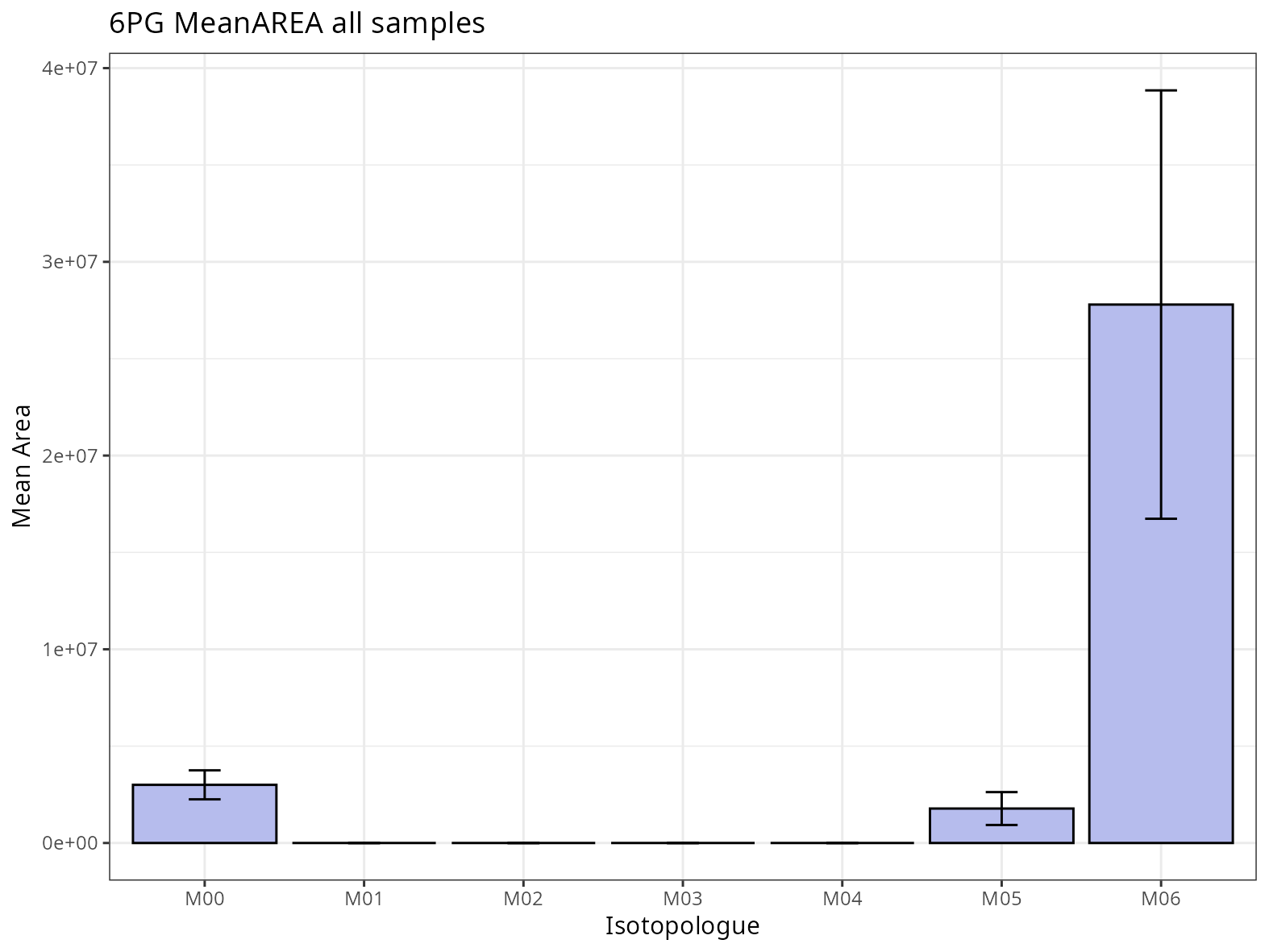

### AREA_SCP_DRib5P.png

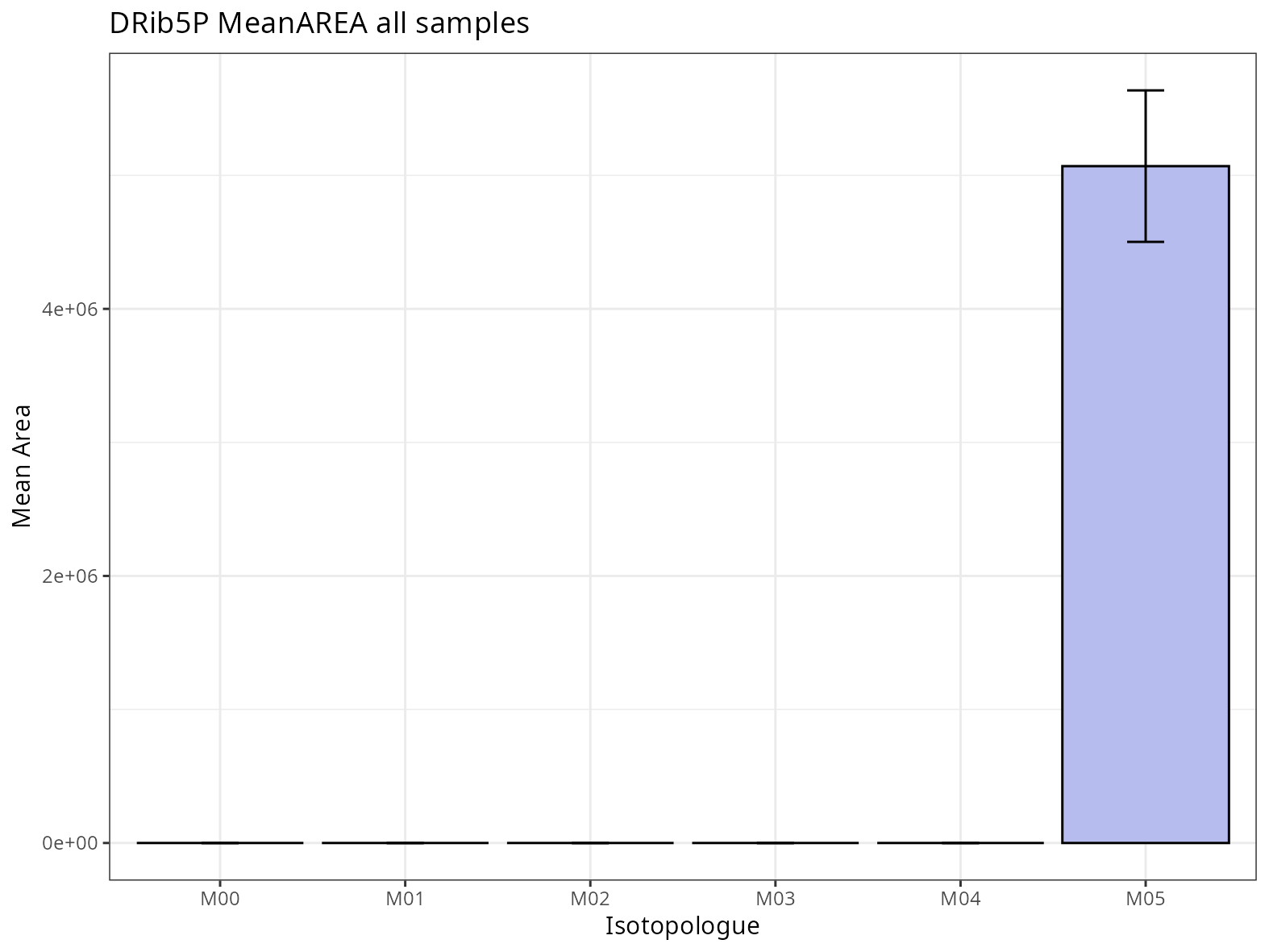

### AREA_SCP_Fru6P.png

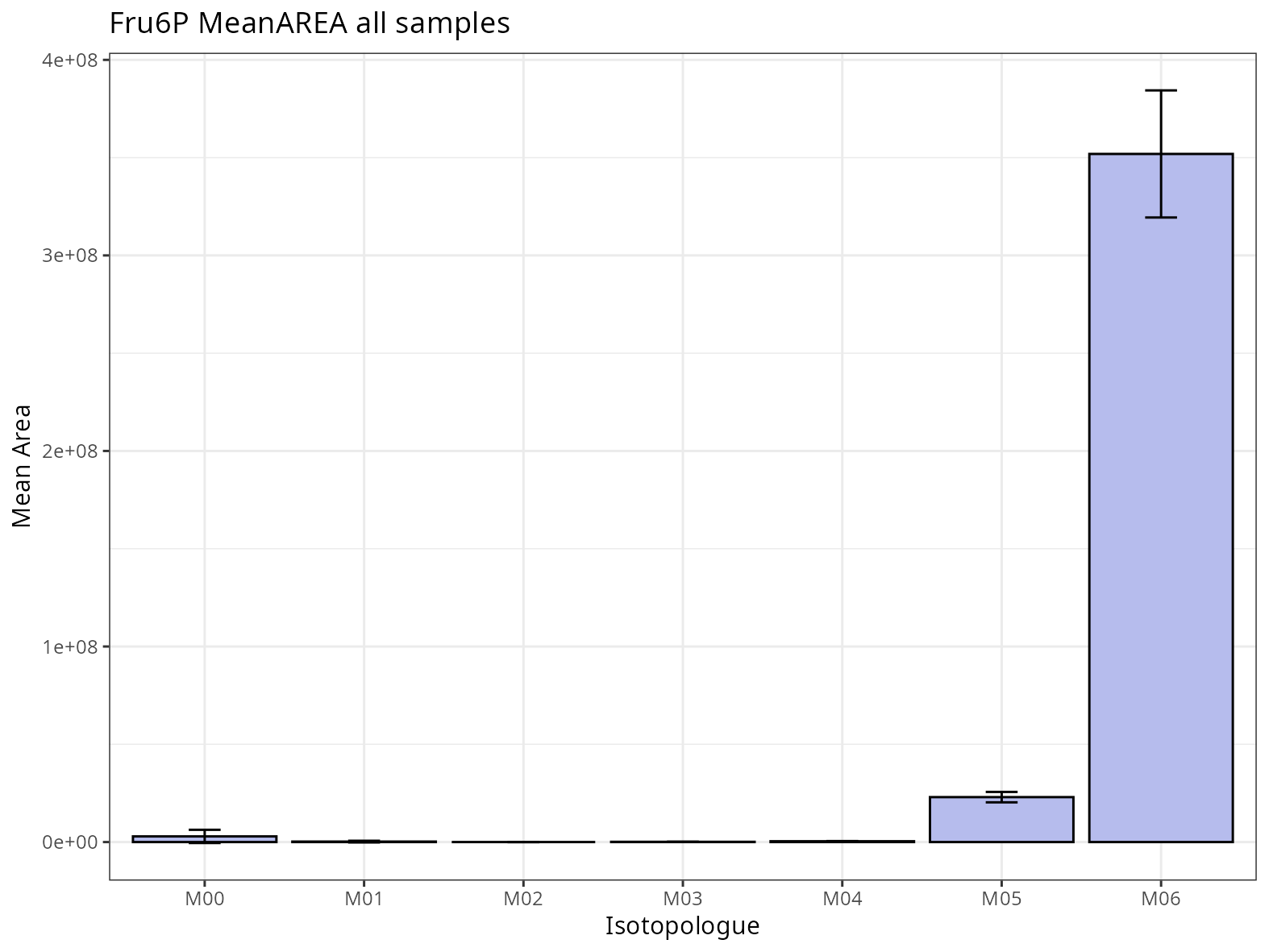

### AREA_SCP_FruBP.png

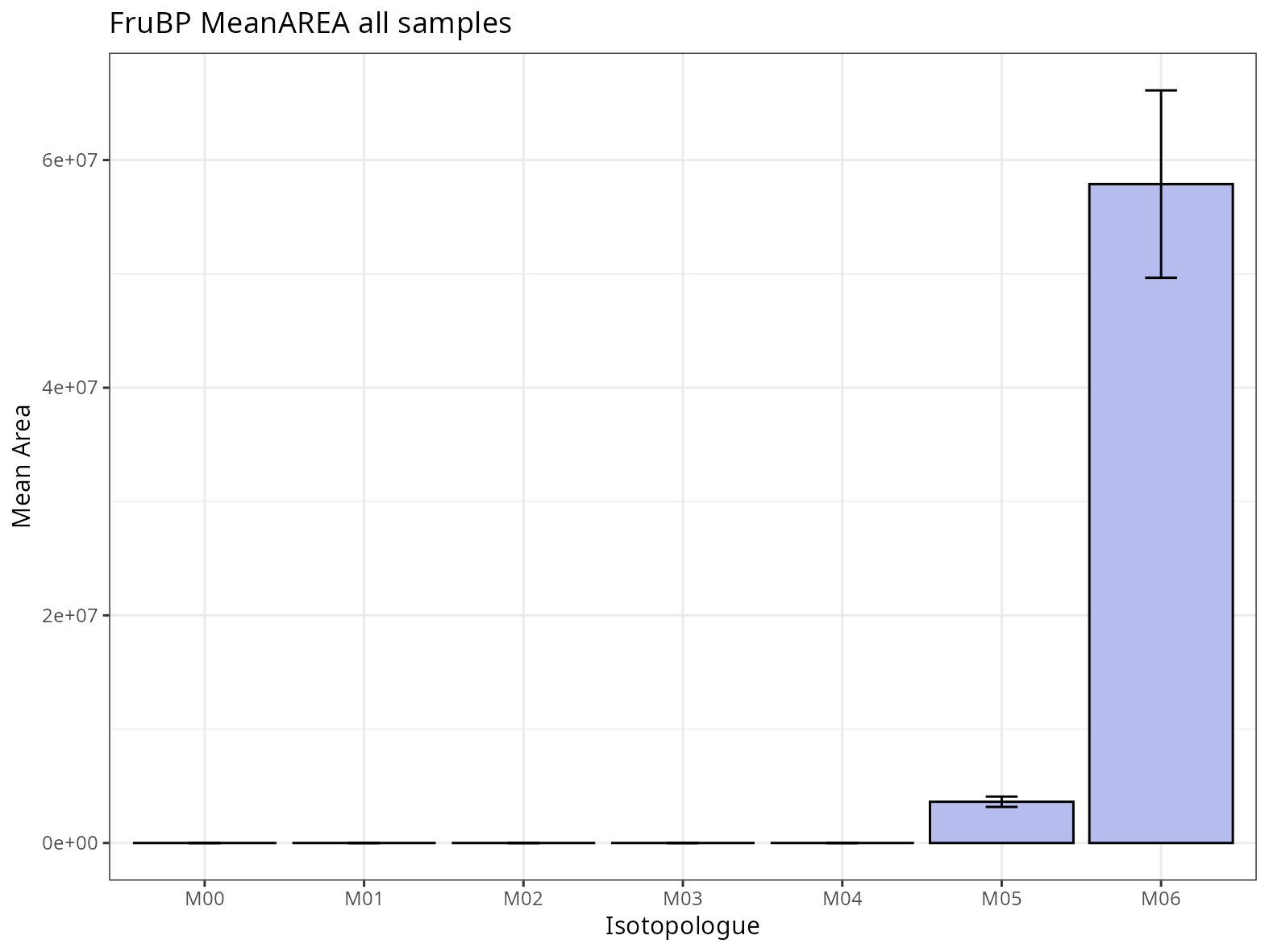

### AREA_SCP_GalN1P.png

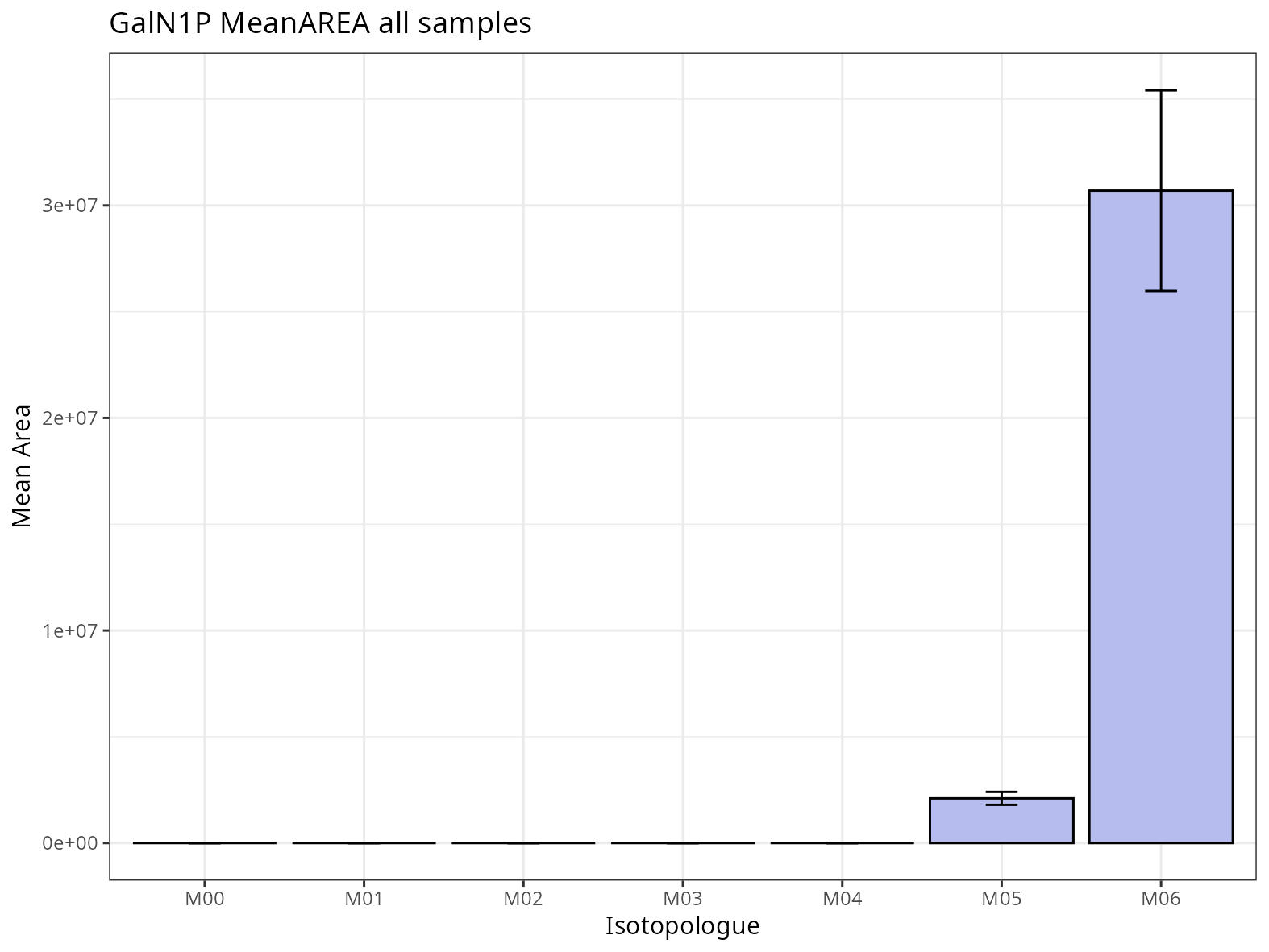

### AREA_SCP_Glc1P.png

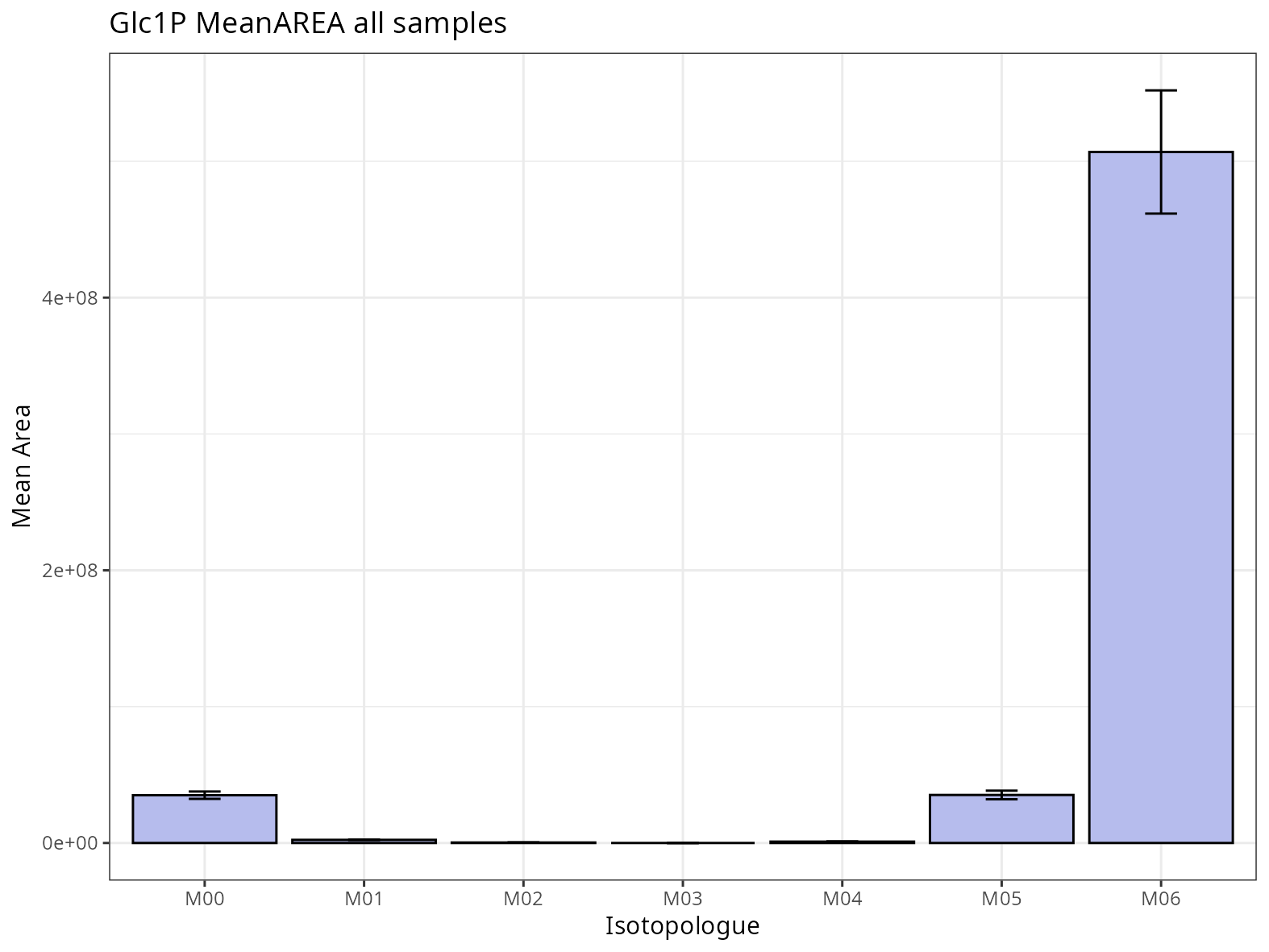

### AREA_SCP_Glc6P.png

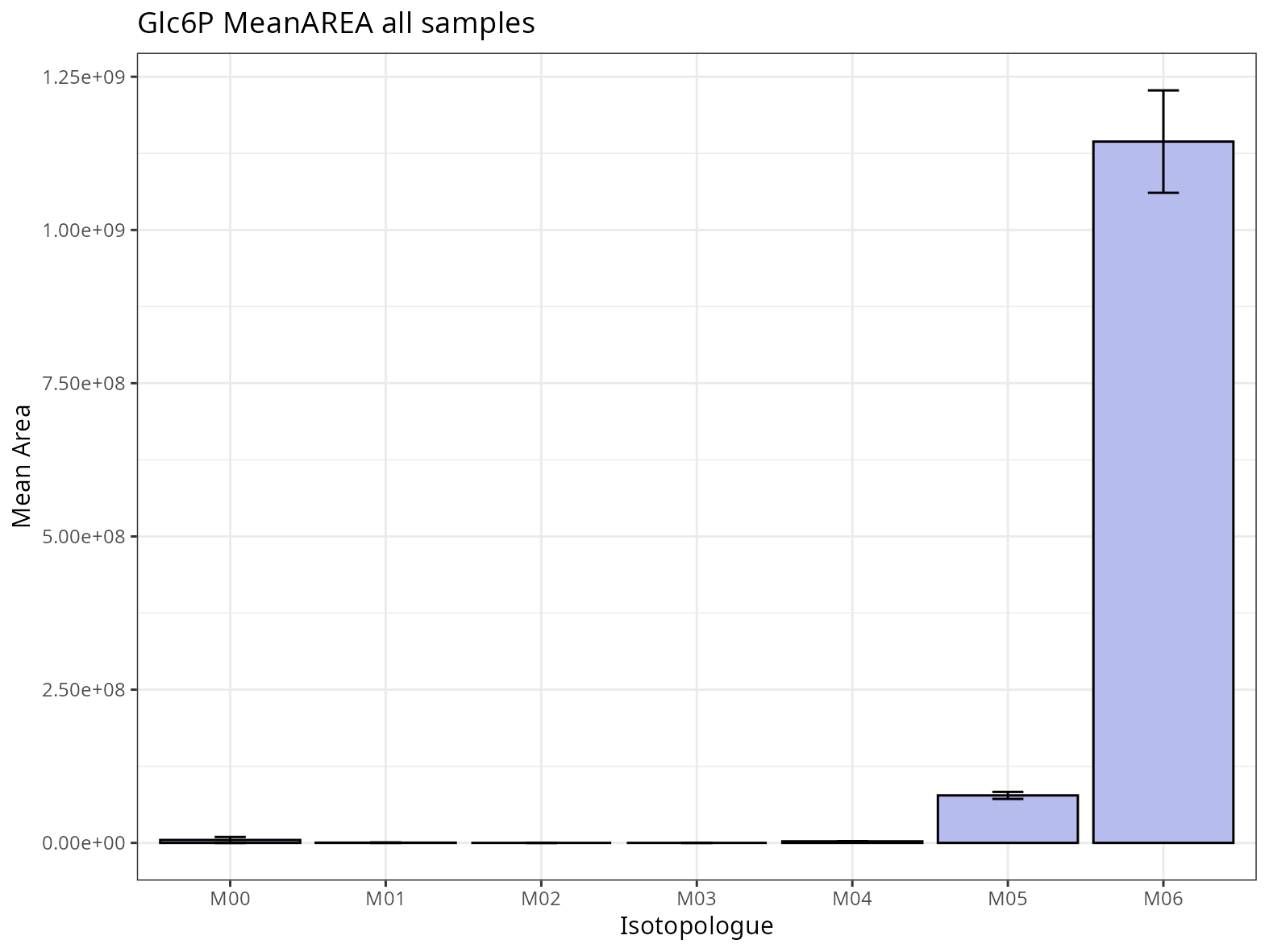

### AREA_SCP_GlcN6P.png

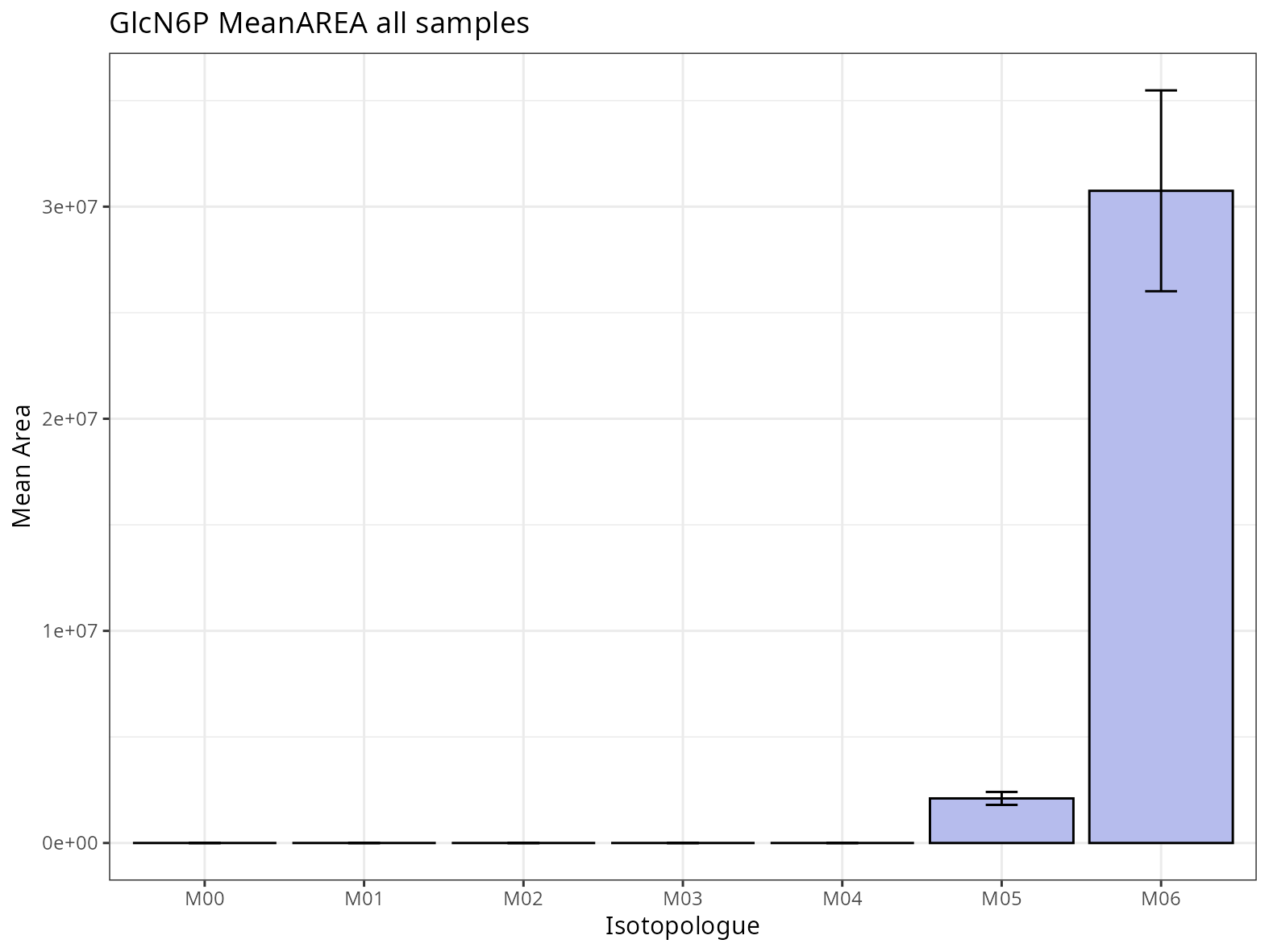

### AREA_SCP_GlcNAc1P.png

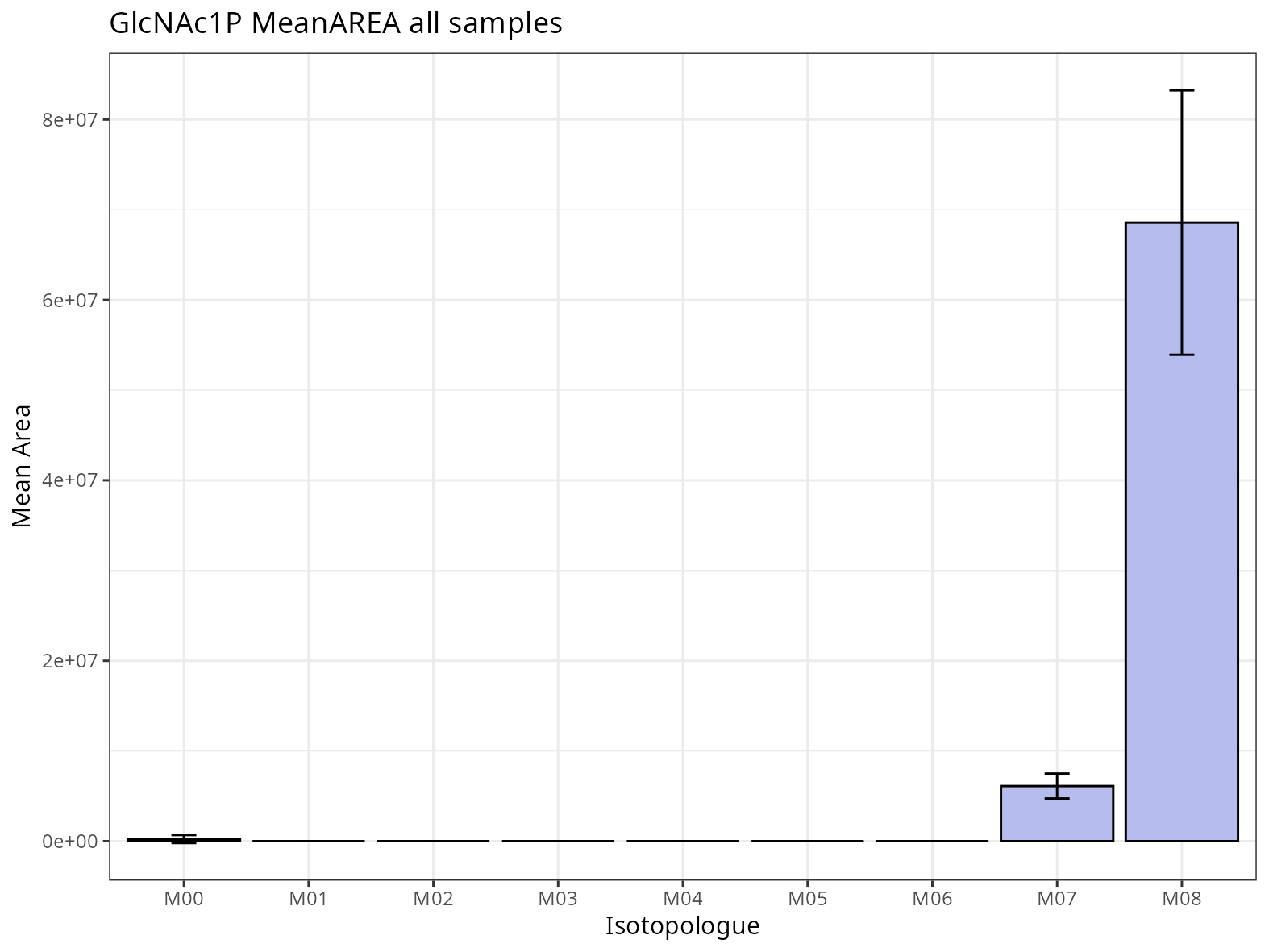

### AREA_SCP_GlcNAc6P.png

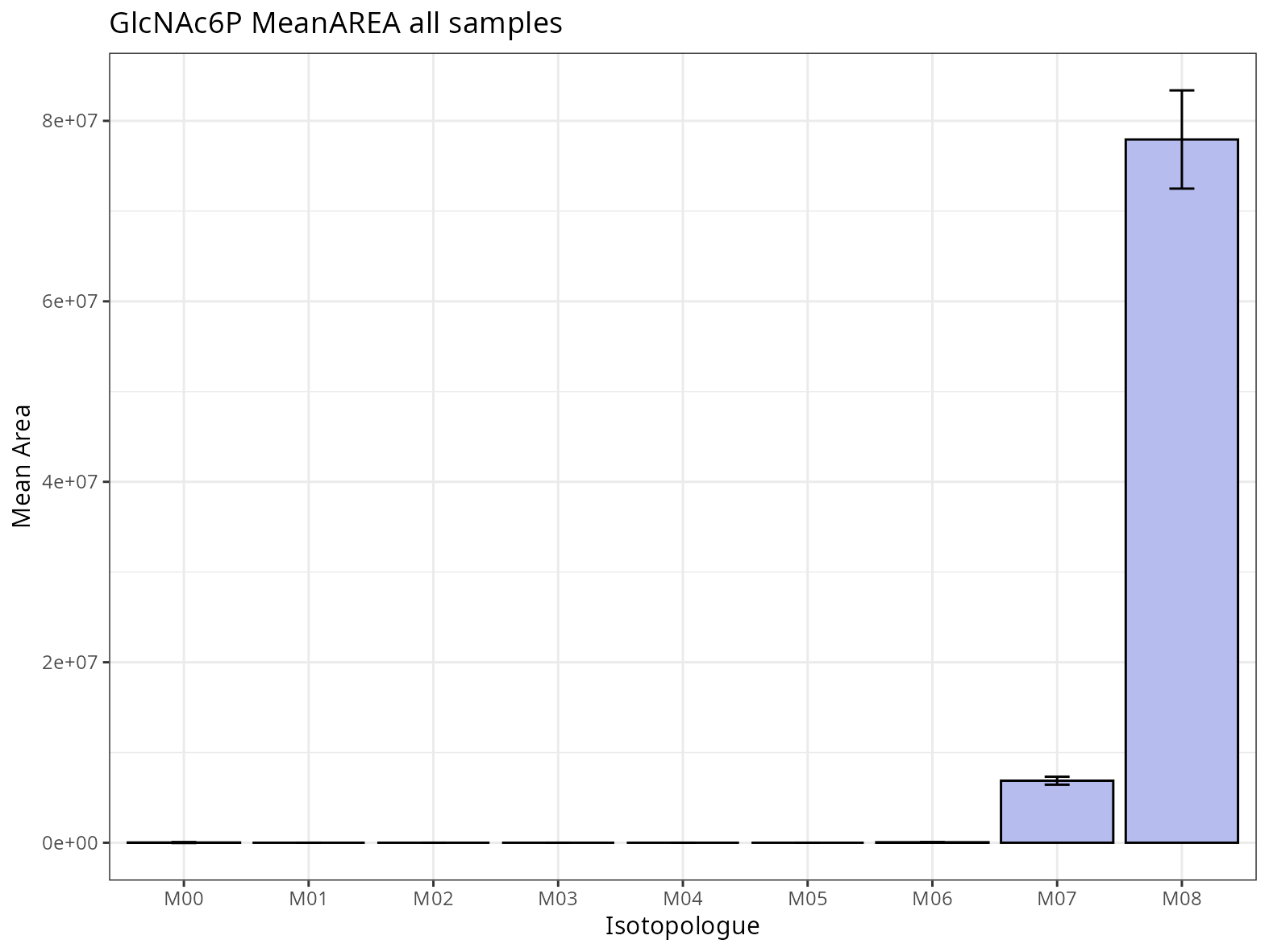

### AREA_SCP_Glycerol3P.png

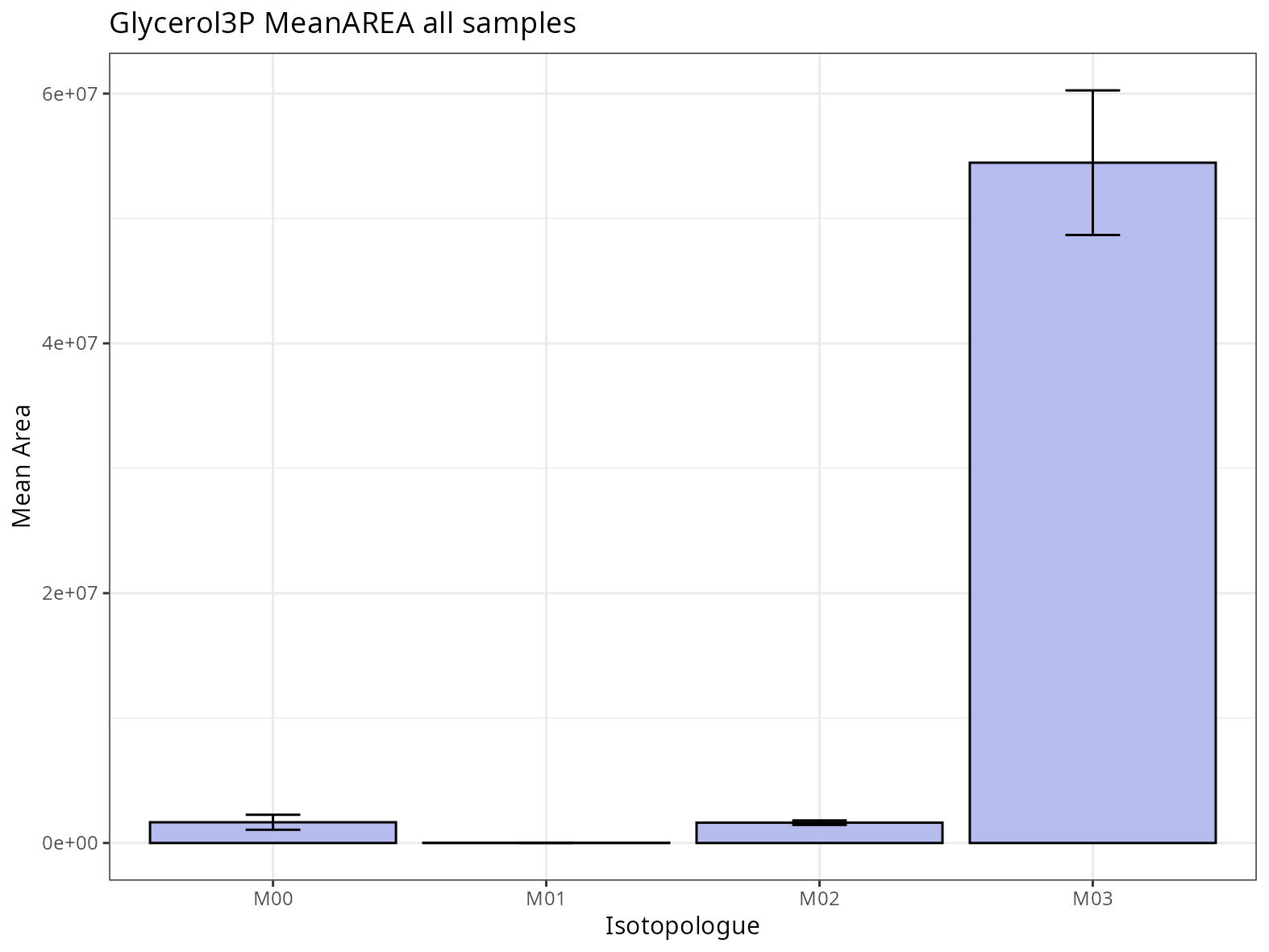

### AREA_SCP_Man6P.png

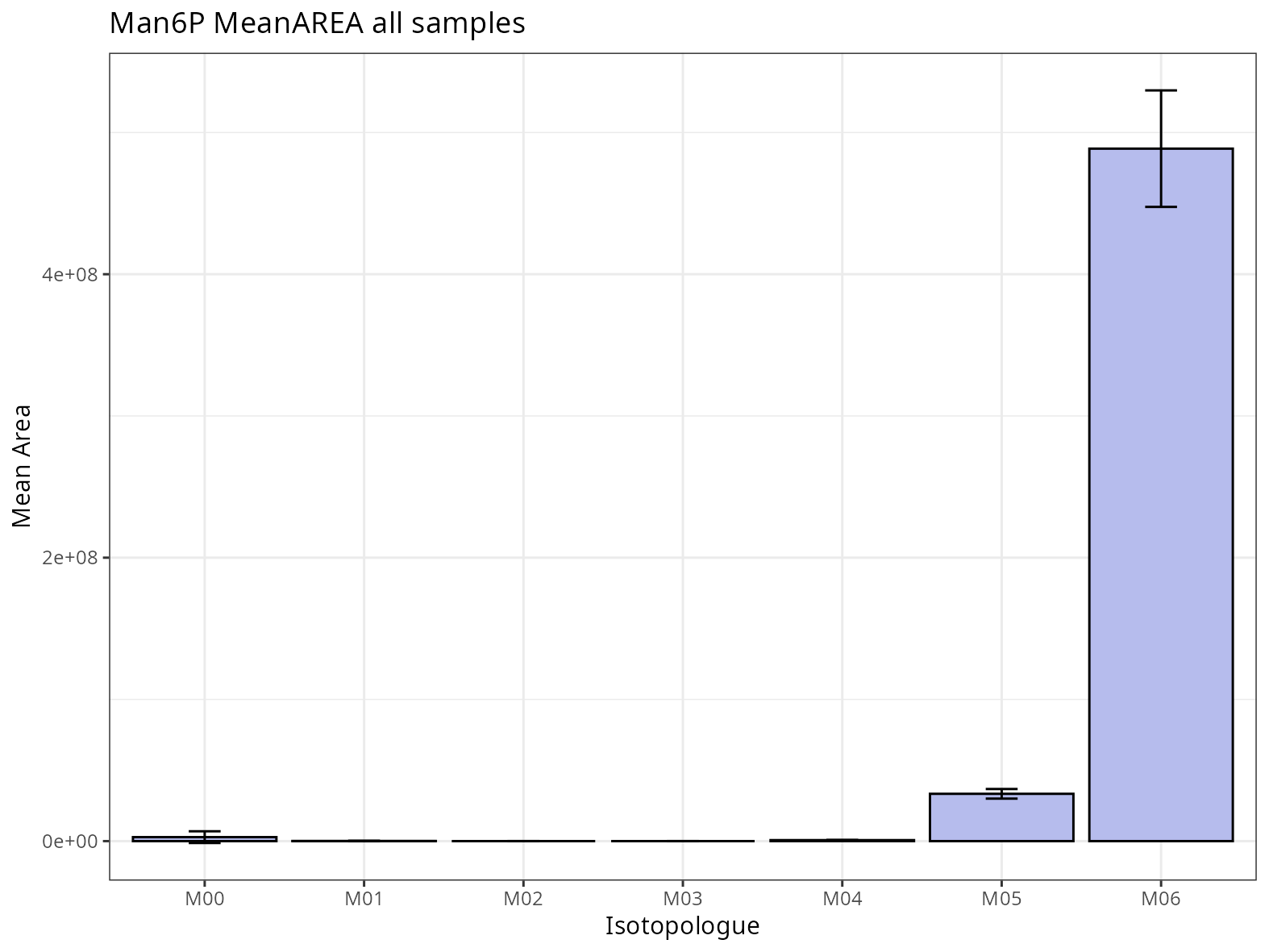

### AREA_SCP_Pent5P.png

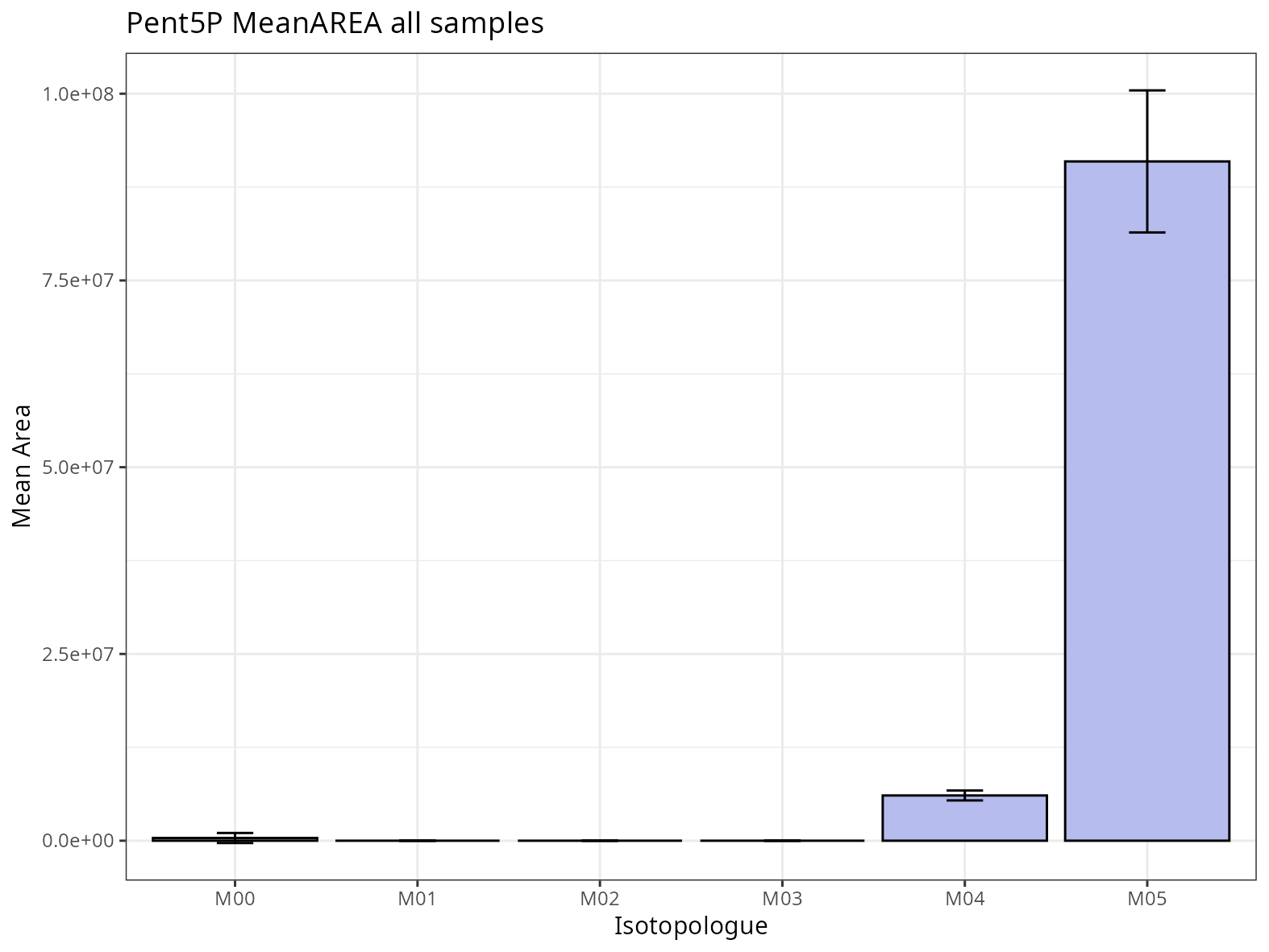

### AREA_SCP_PEP.png

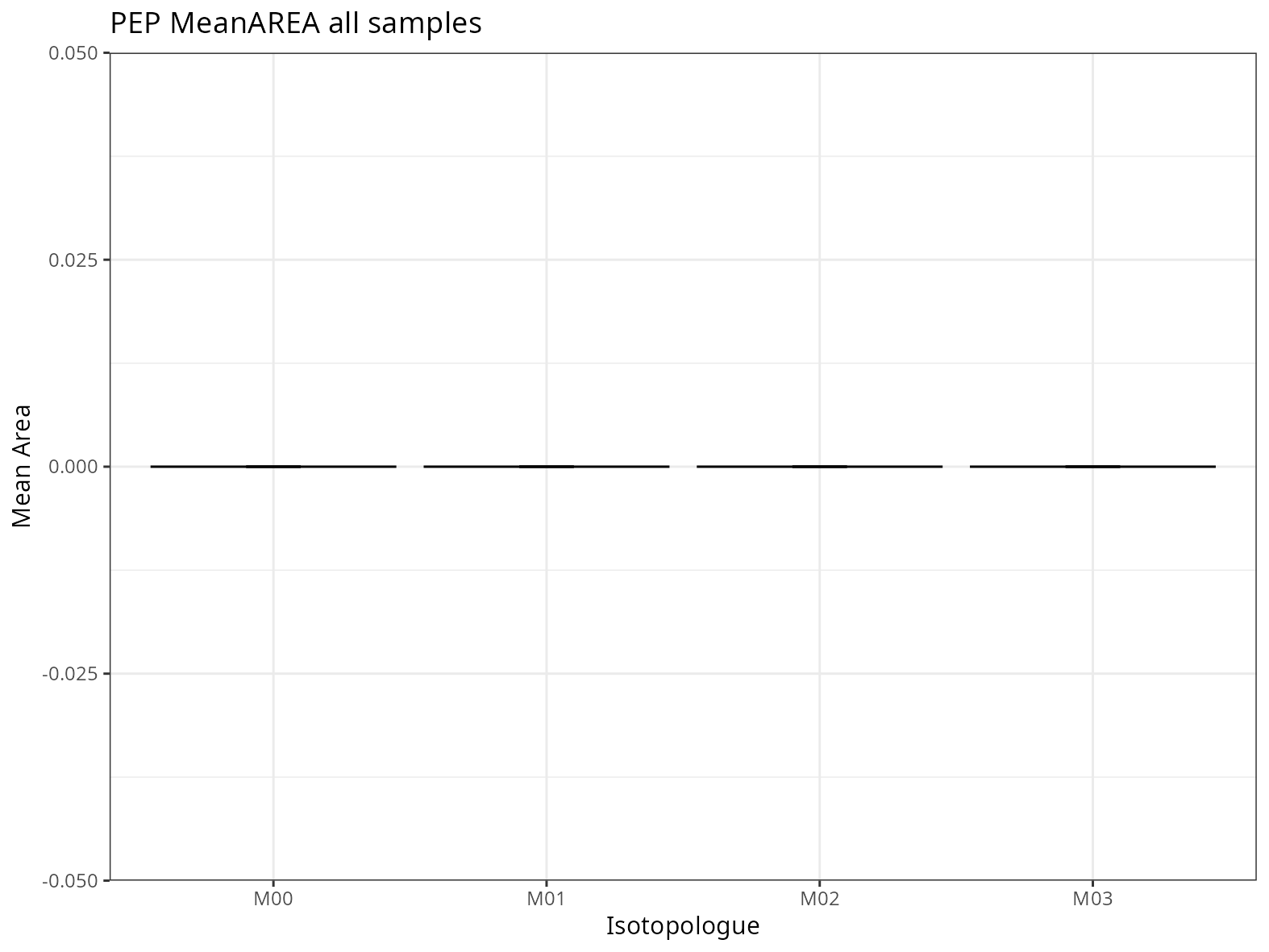

### AREA_SCP_PSer.png

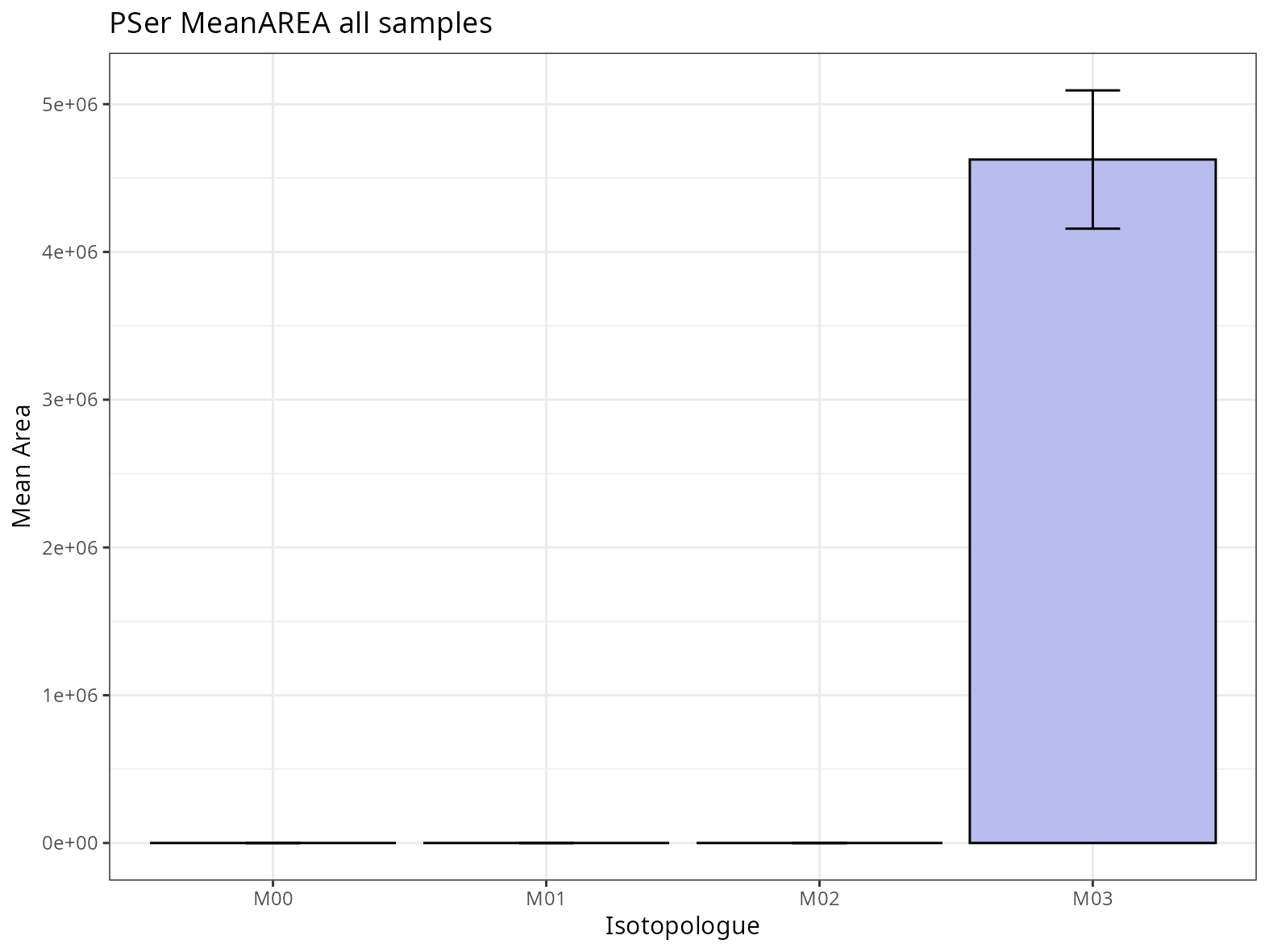

### AREA_SCP_Rib1P.png

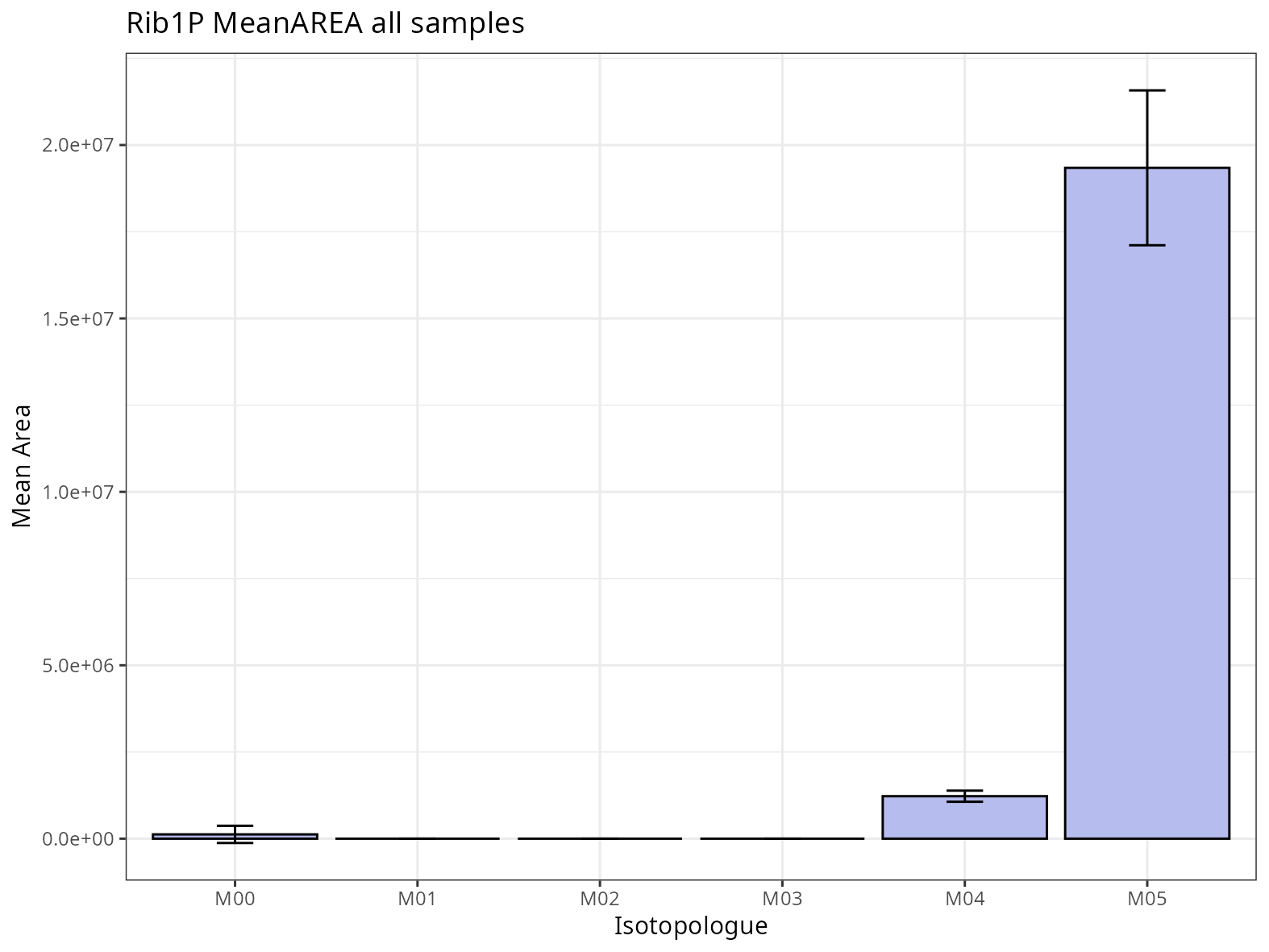

### AREA_SCP_RibuBP.png

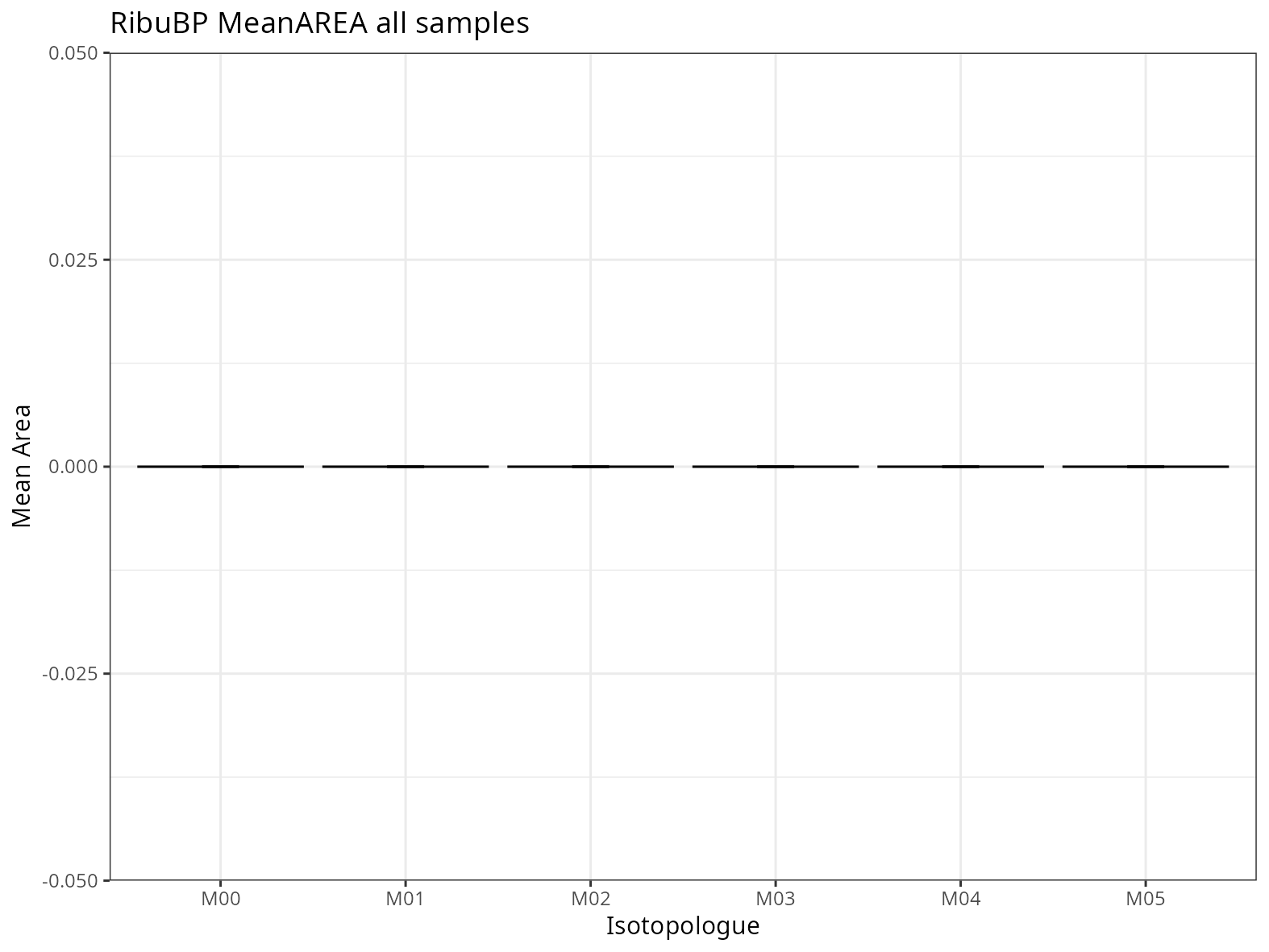

### AREA_SCP_Sed7P.png

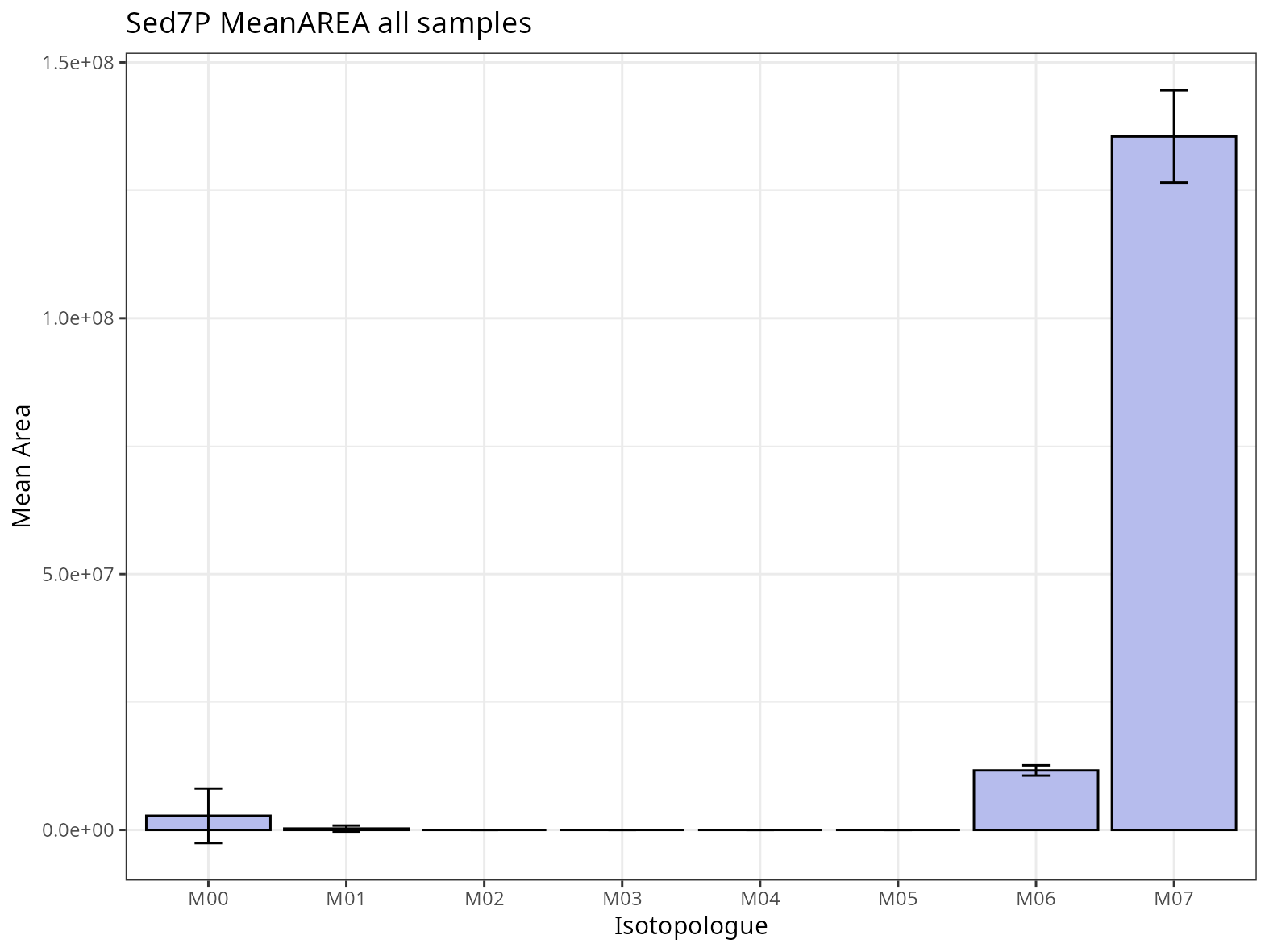

### AREA_SCP_Shi3P.png

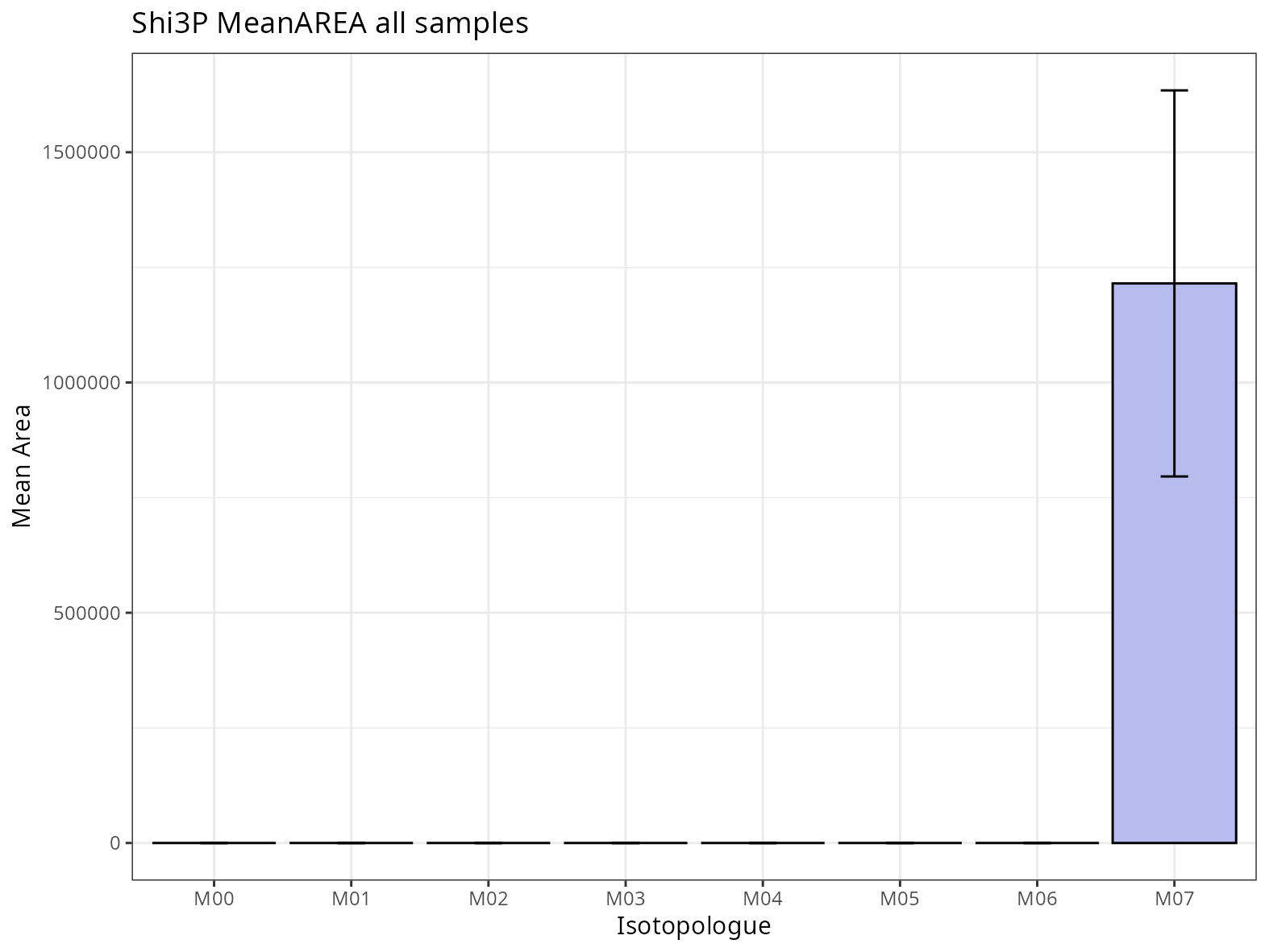

### AREA_SN_ADP.png

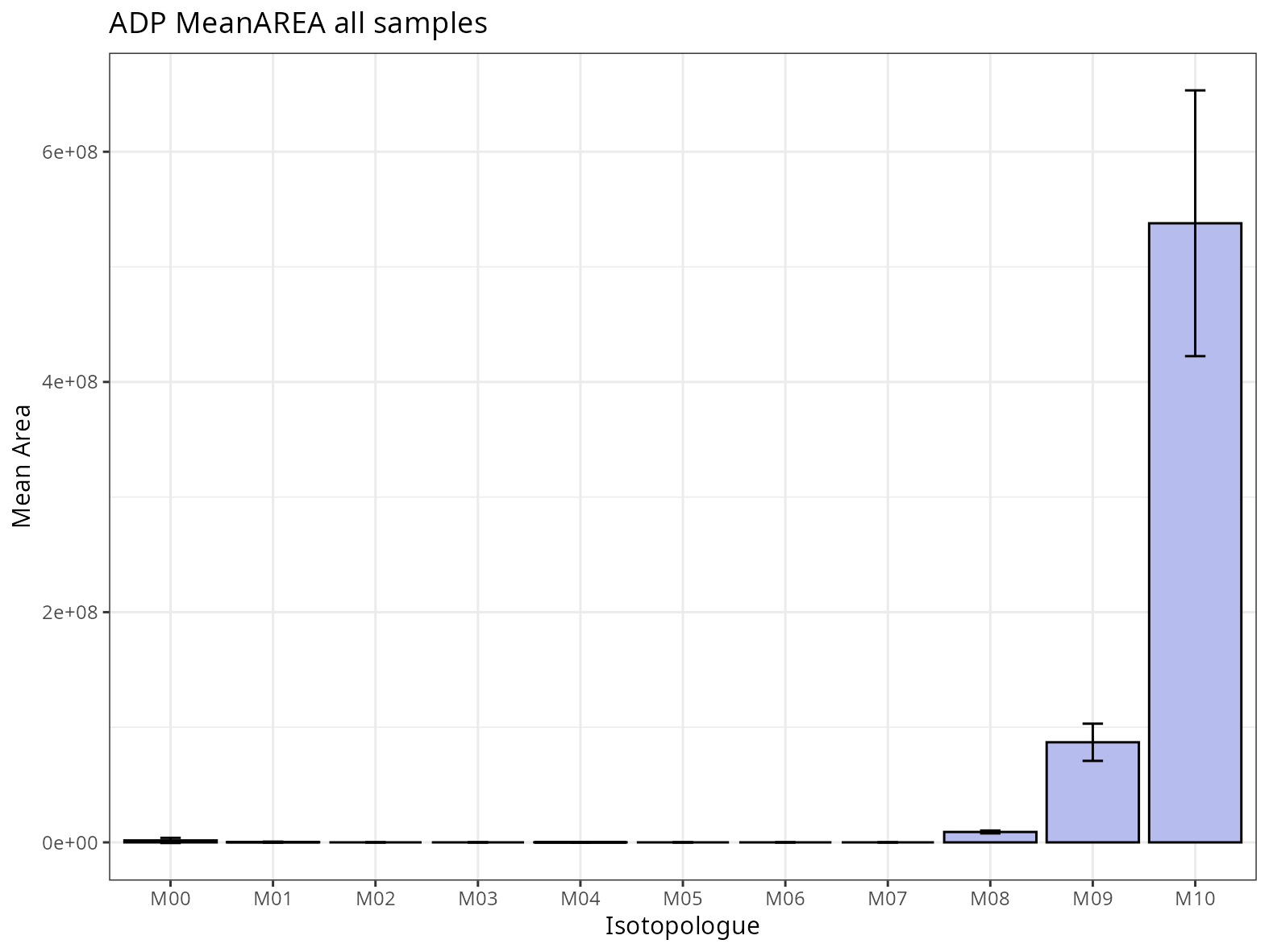

### AREA_SN_AMP.png

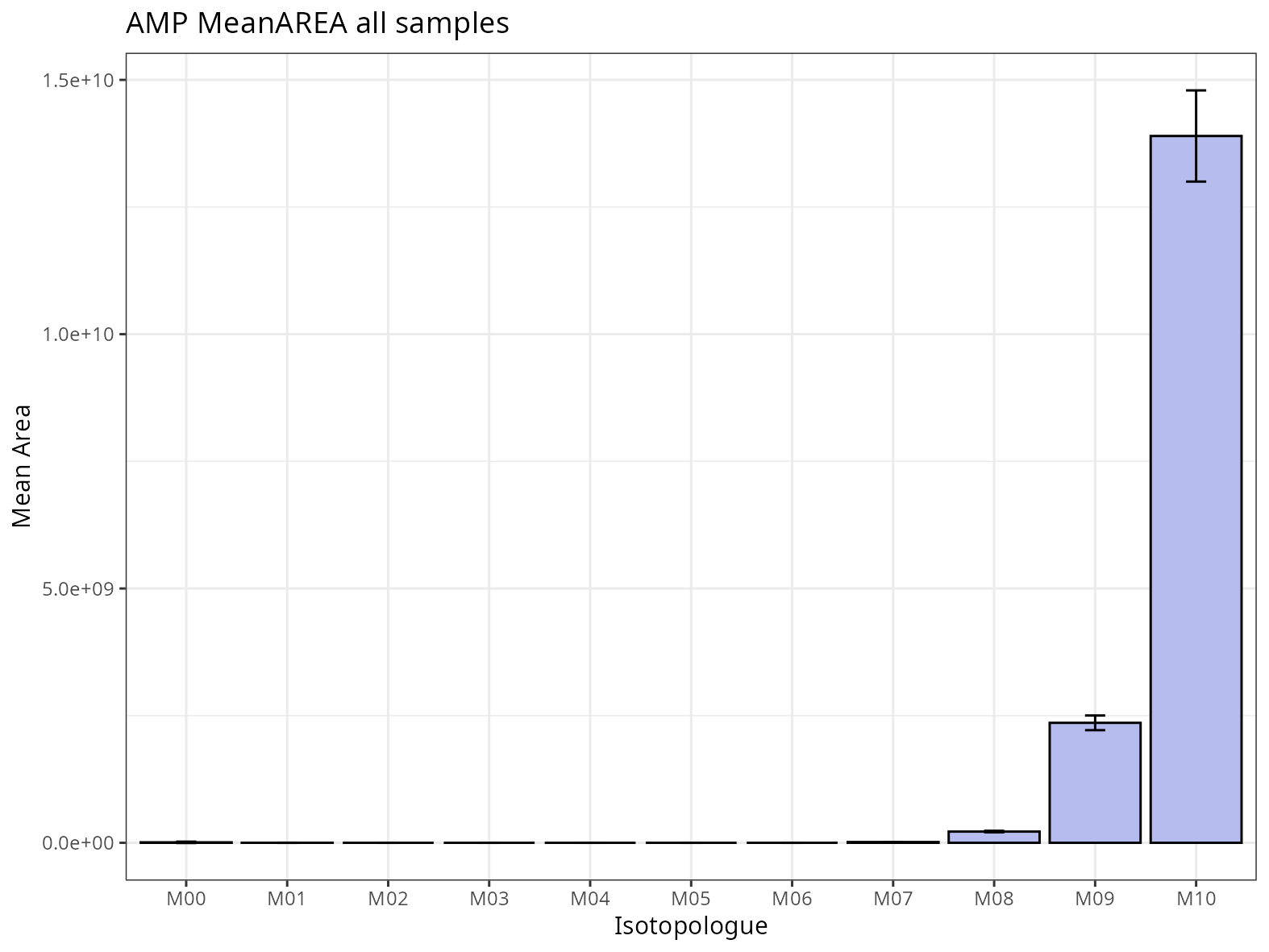

### AREA_SN_ATP.png

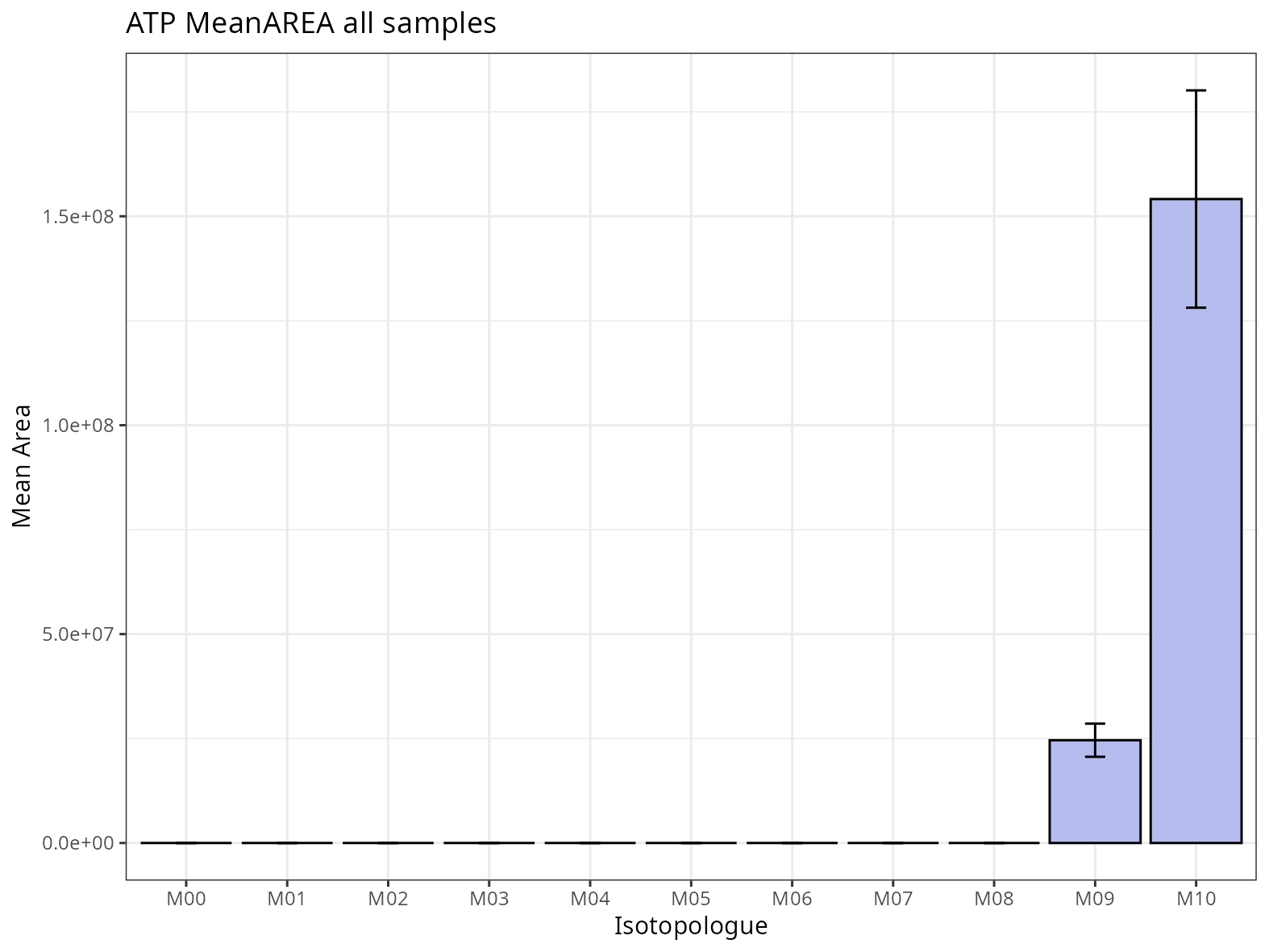

### AREA_SN_cAMP.png

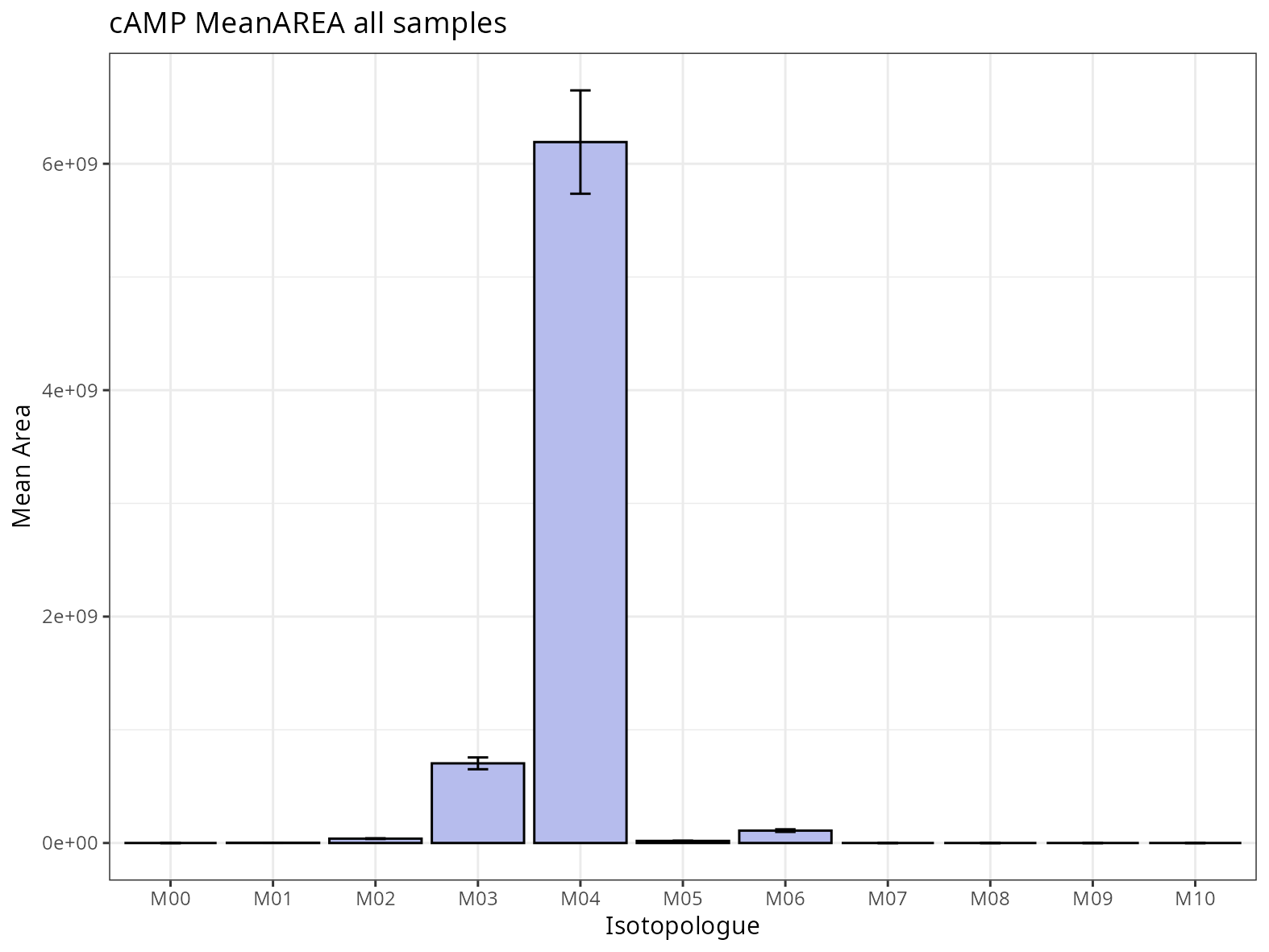

### AREA_SN_CDP.png

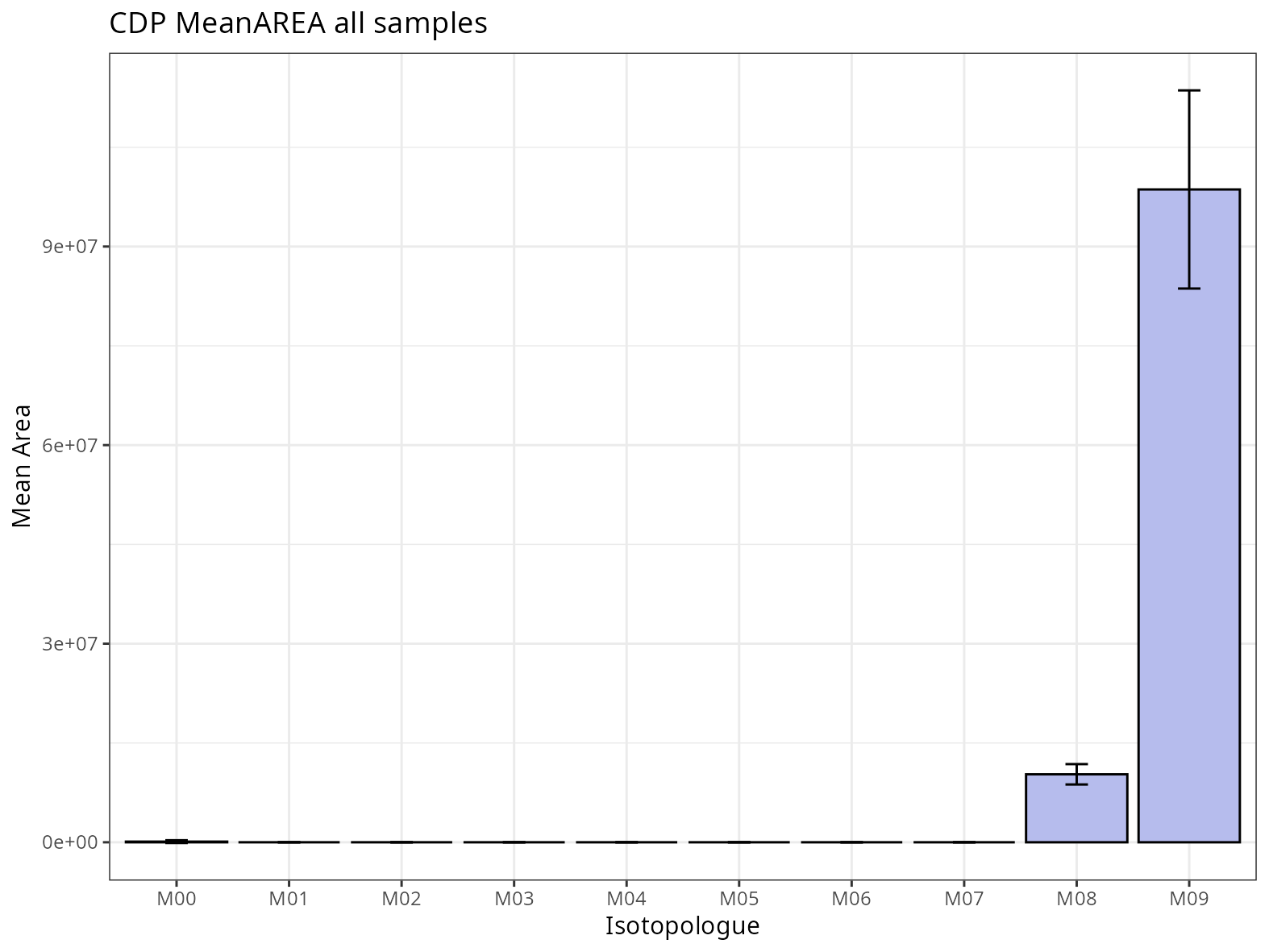

### AREA_SN_cGMP.png

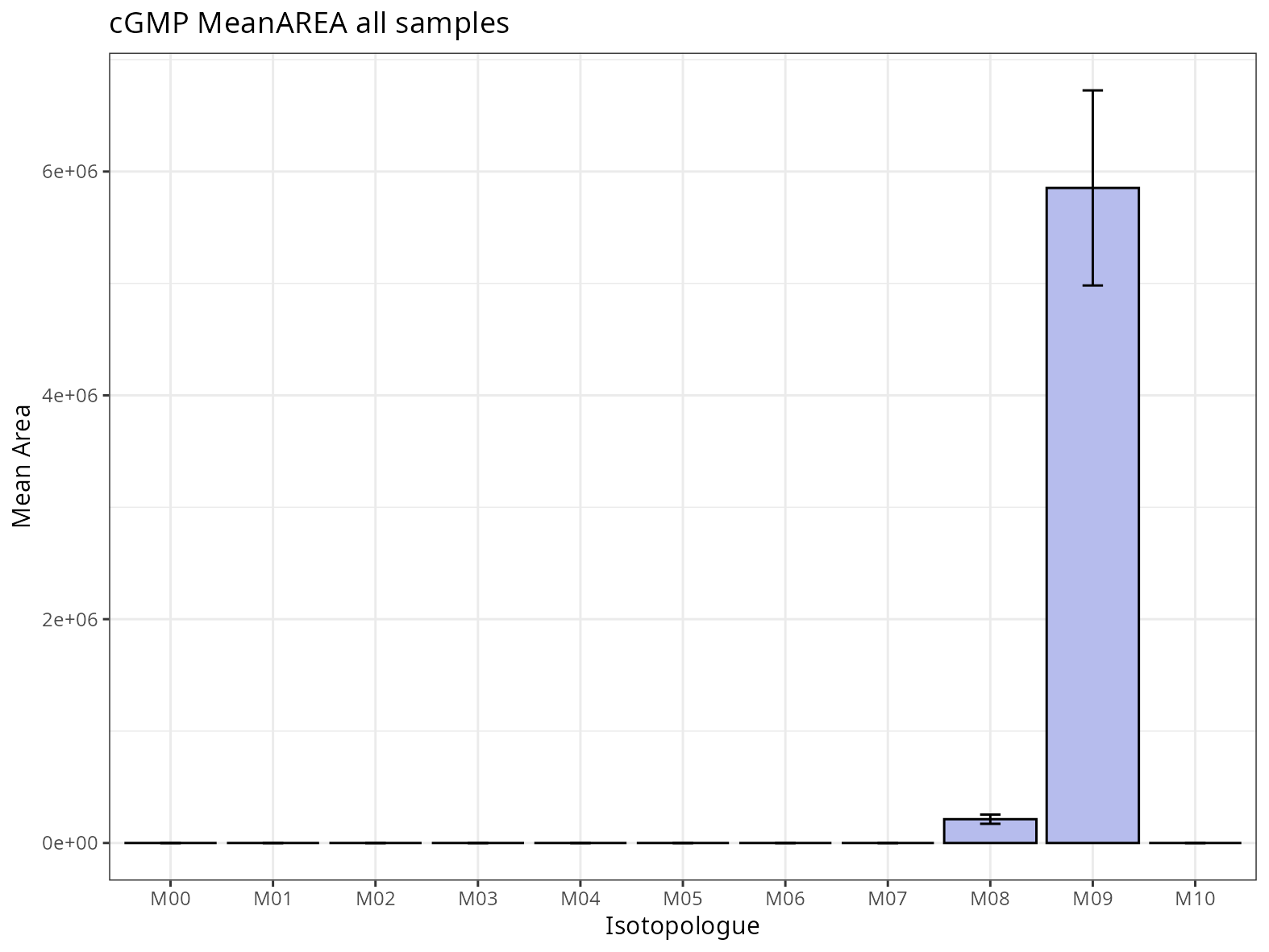

### AREA_SN_CMP.png

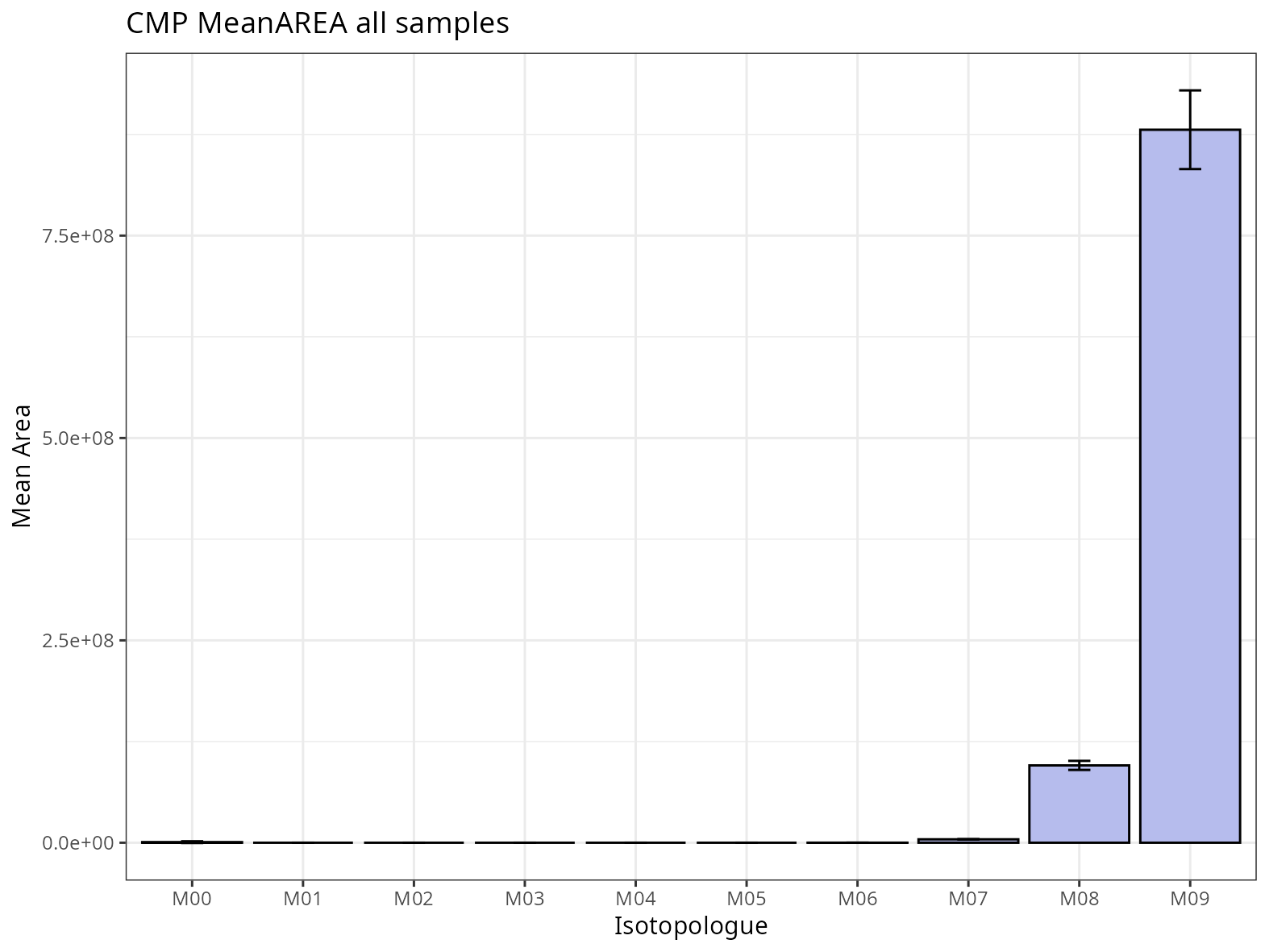

### AREA_SN_CTP.png

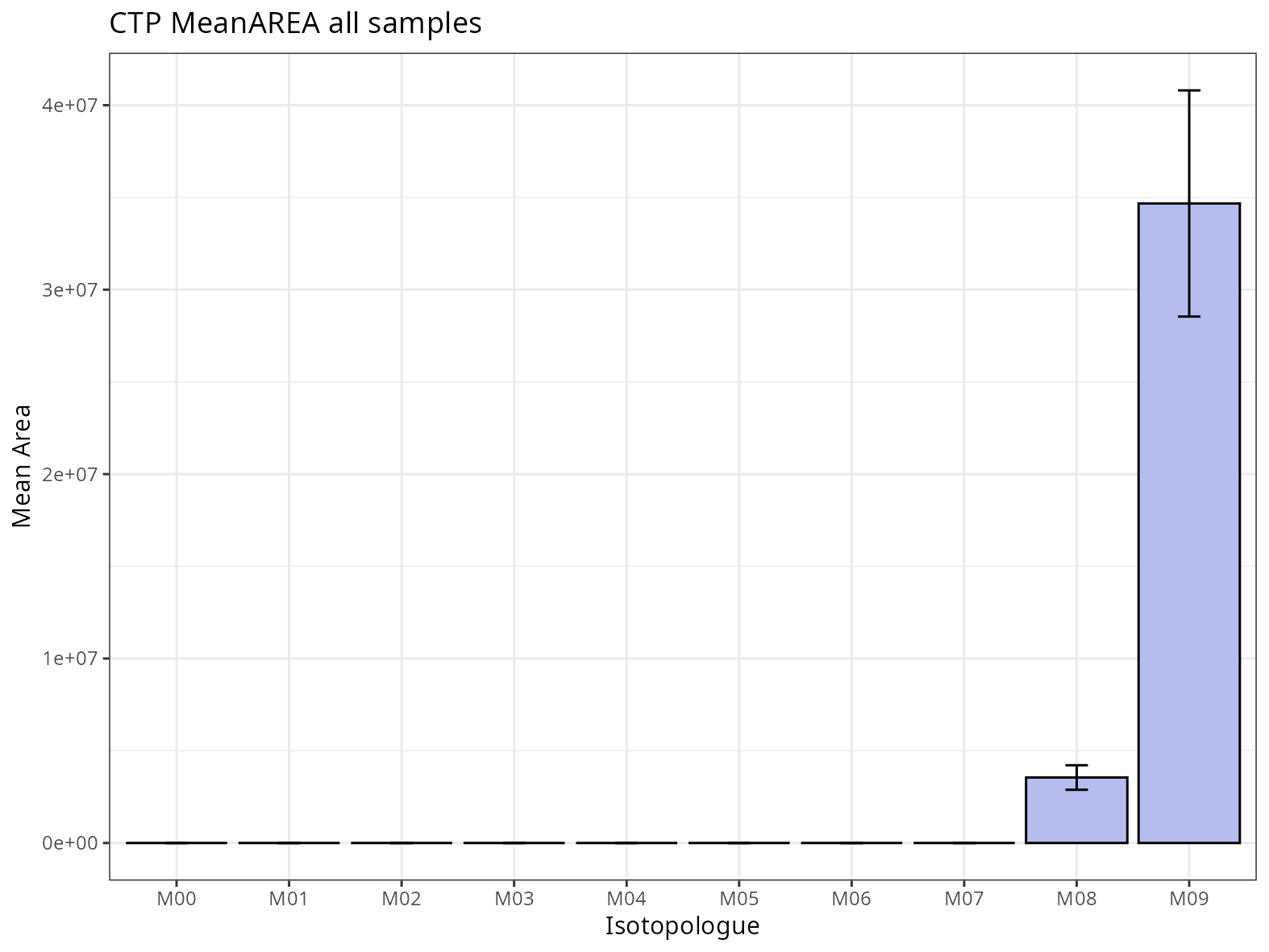

### AREA_SN_dATP.png

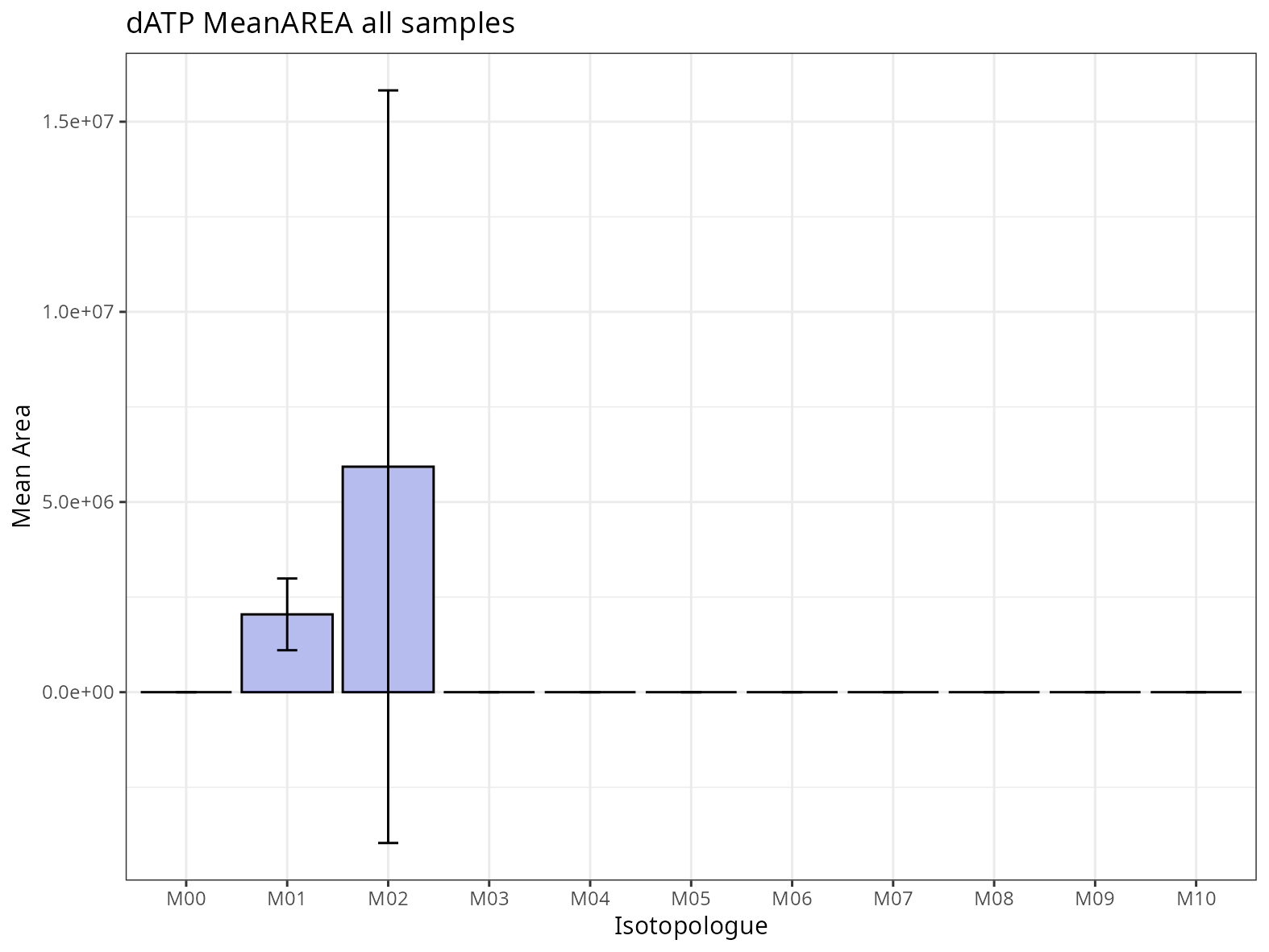

### AREA_SN_dCMP.png

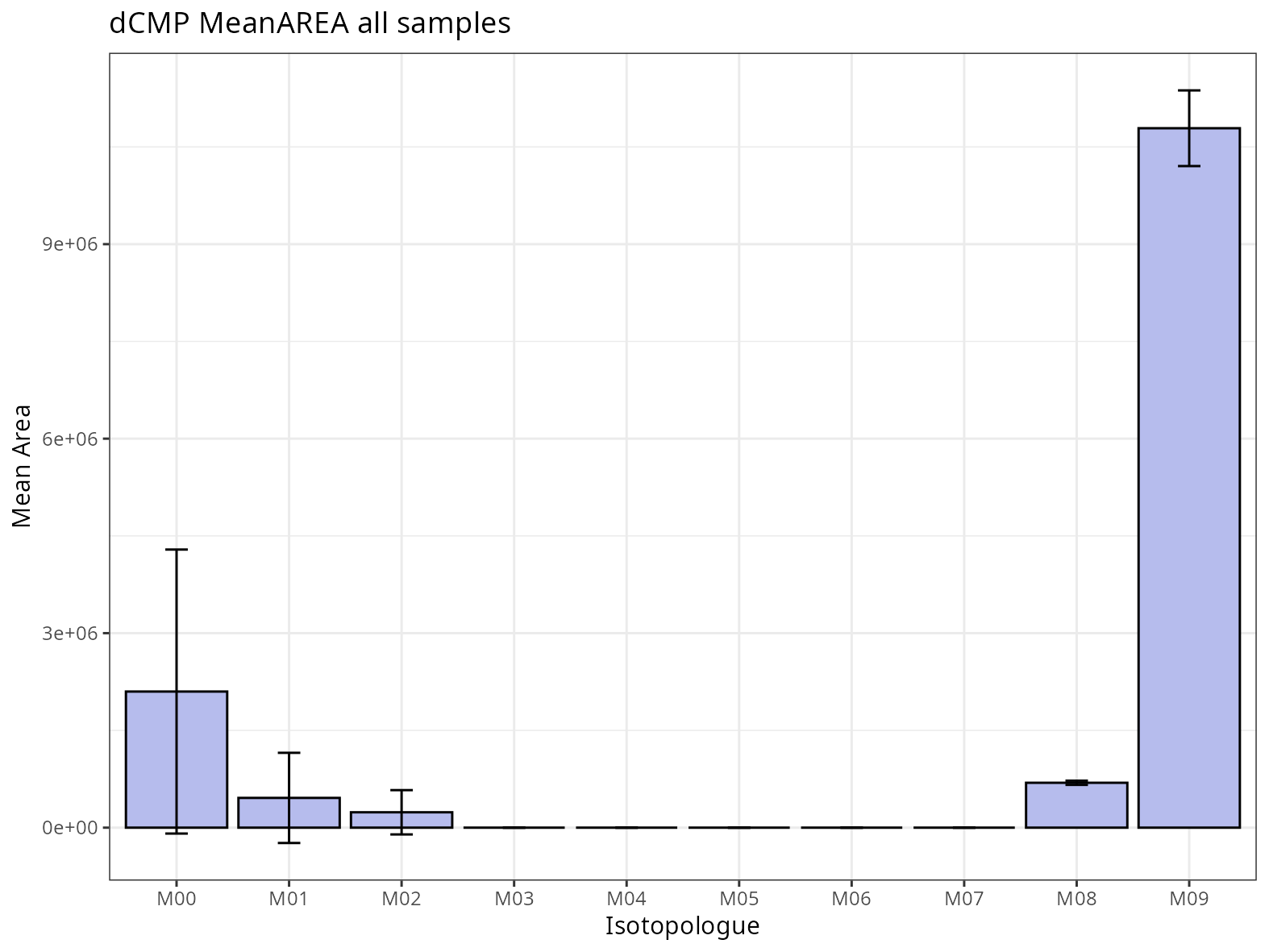

### AREA_SN_GDP.png

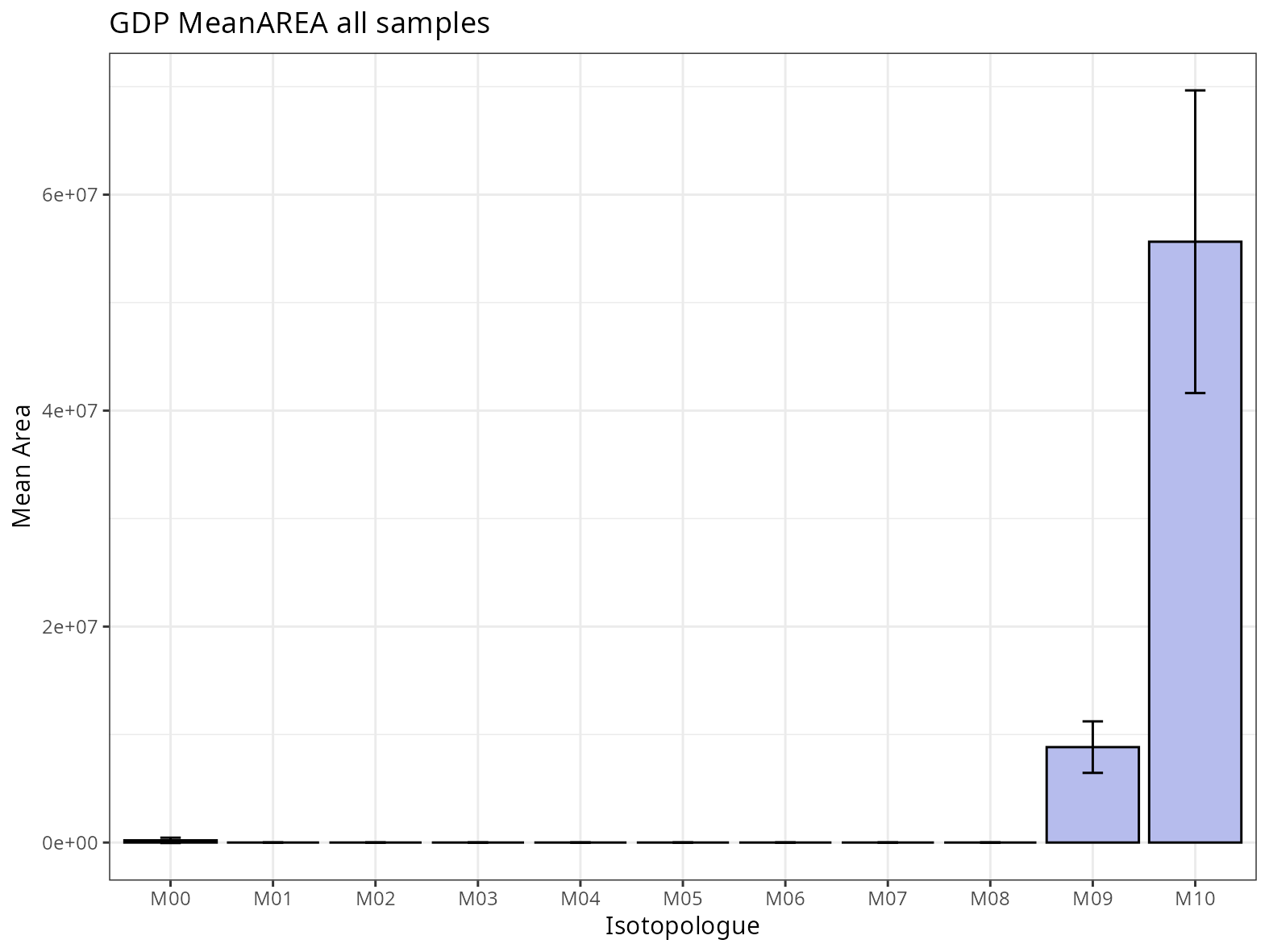

### AREA_SN_GDPMan.png

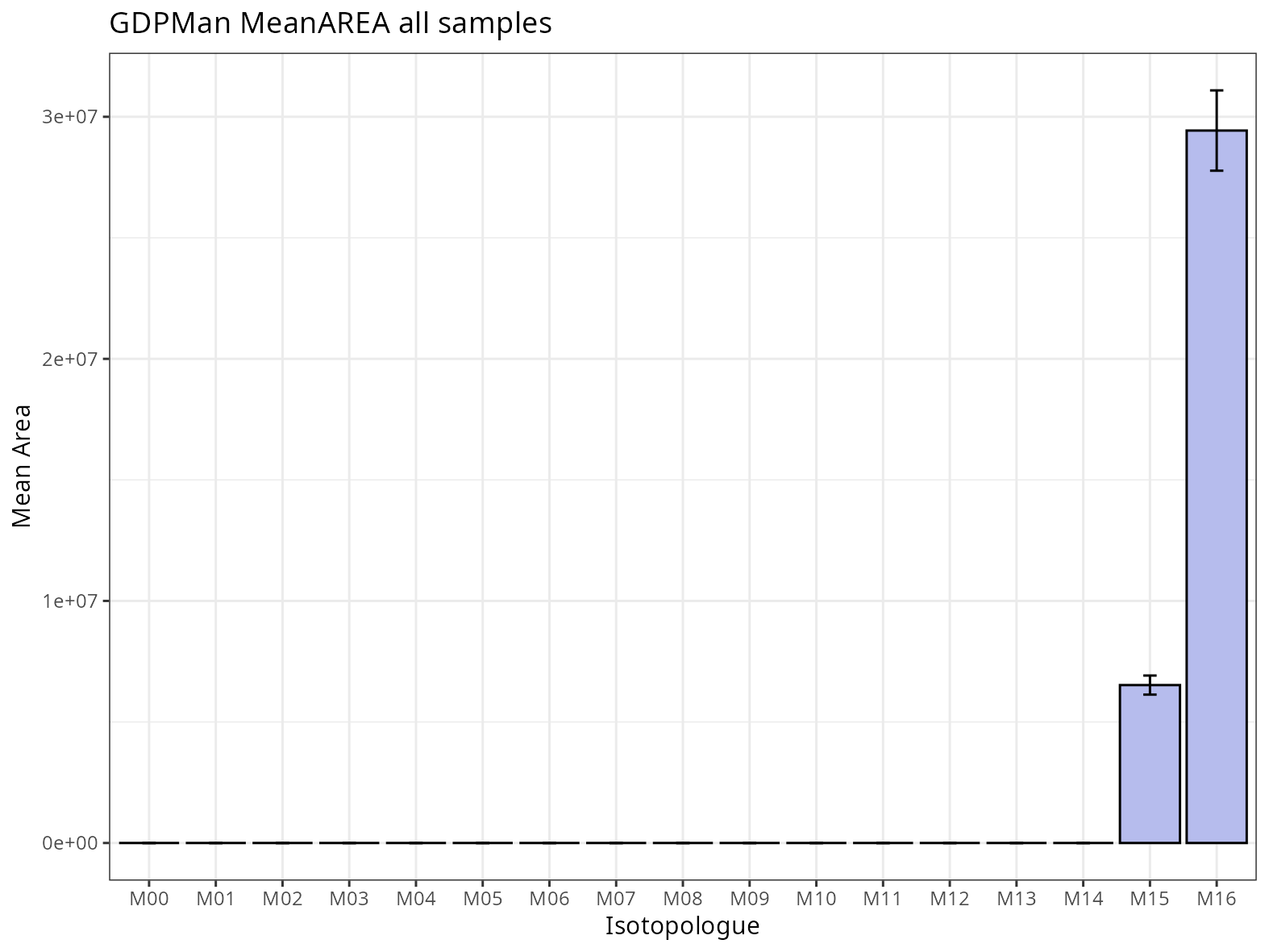

### AREA_SN_GMP.png

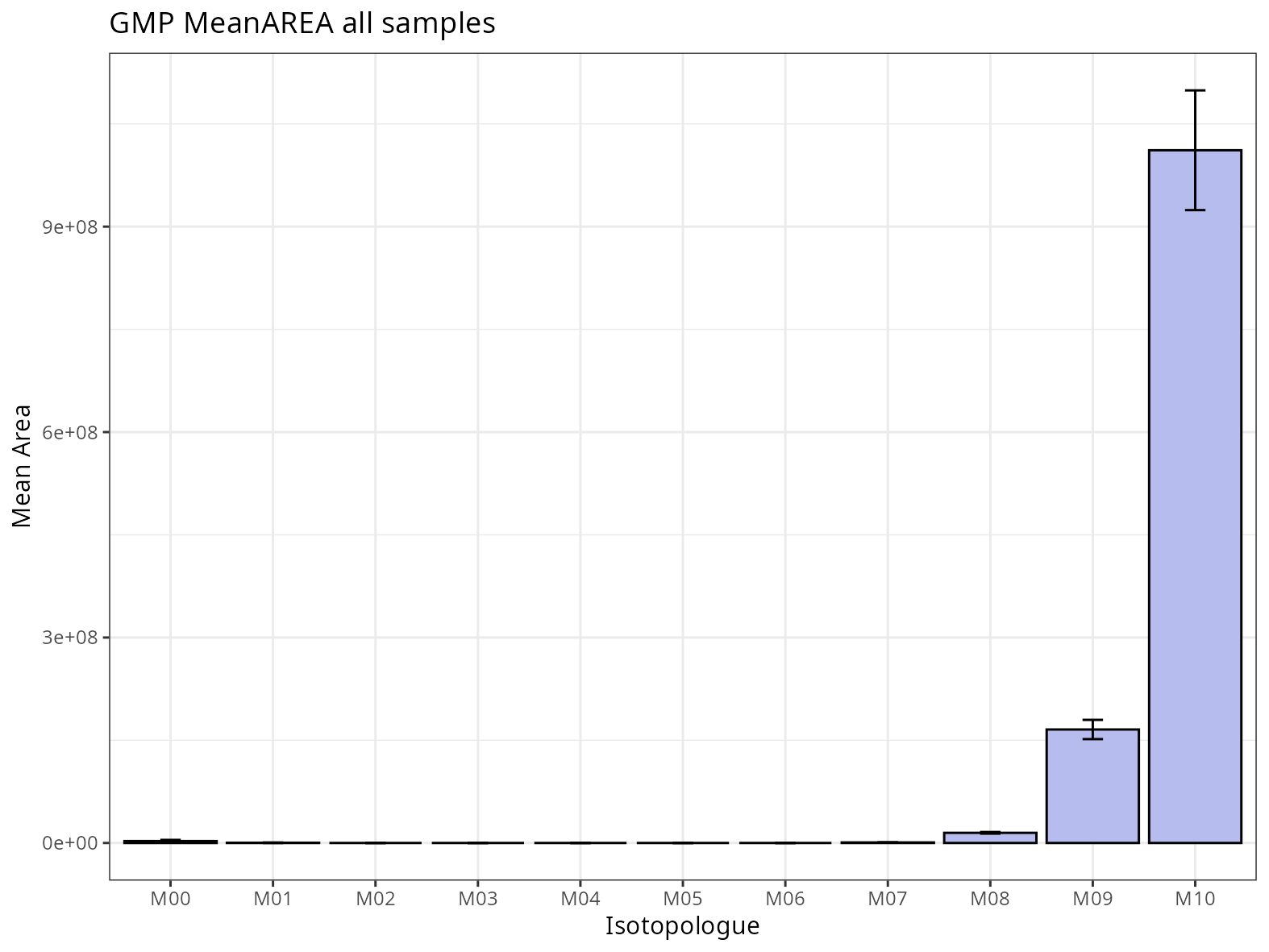

### AREA_SN_GTP.png

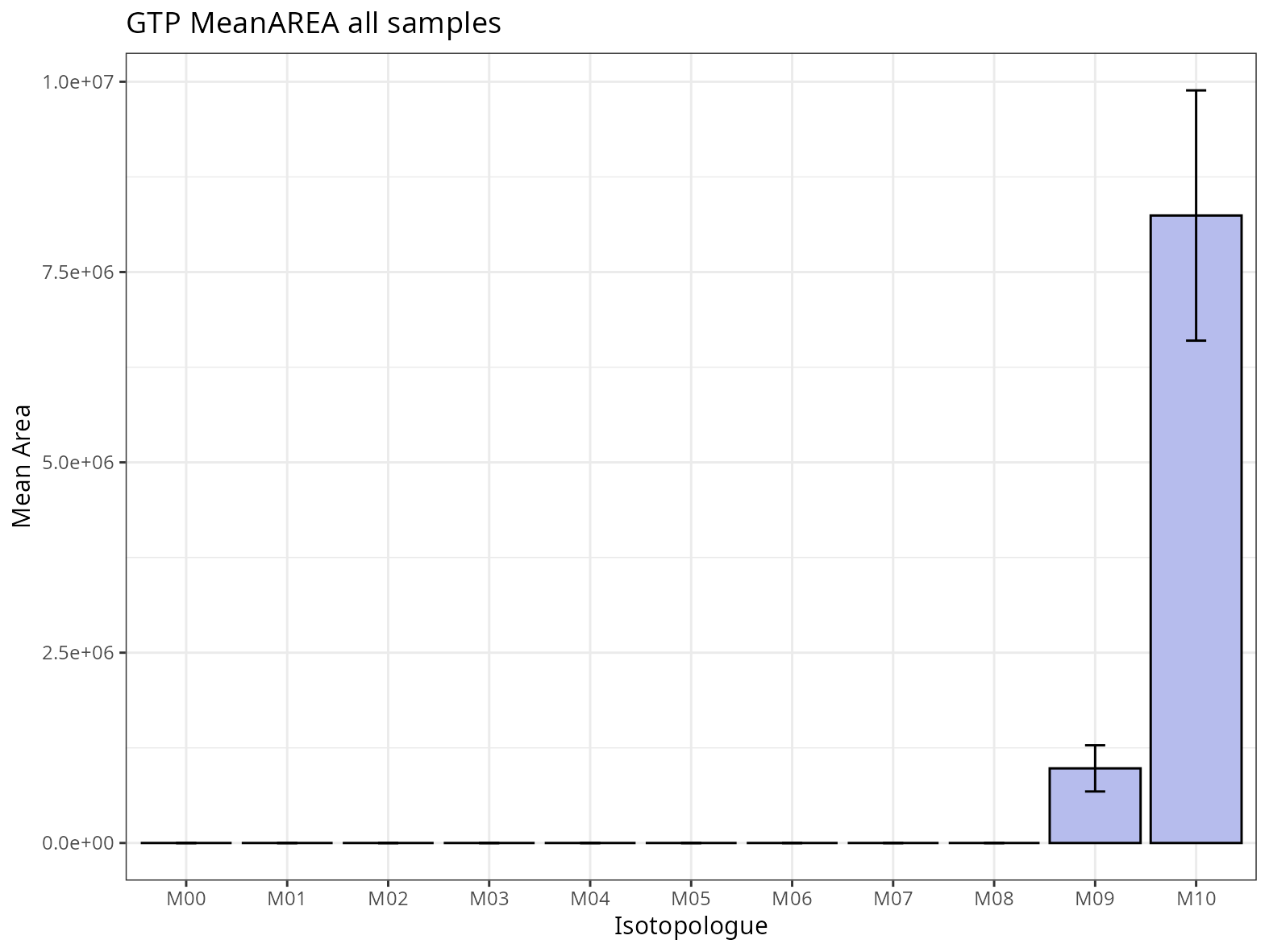

### AREA_SN_IMP.png

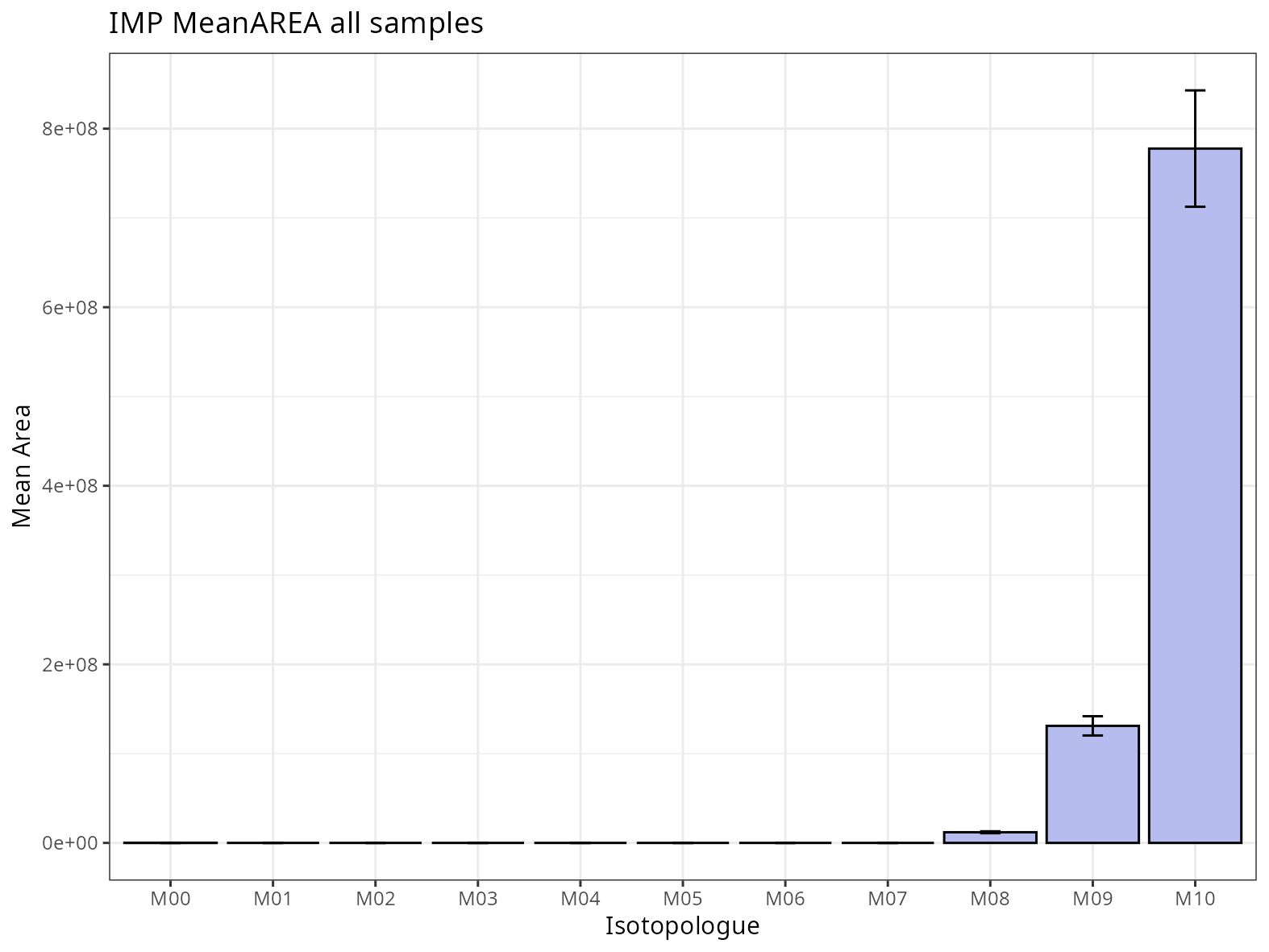

### AREA_SN_UDP.png

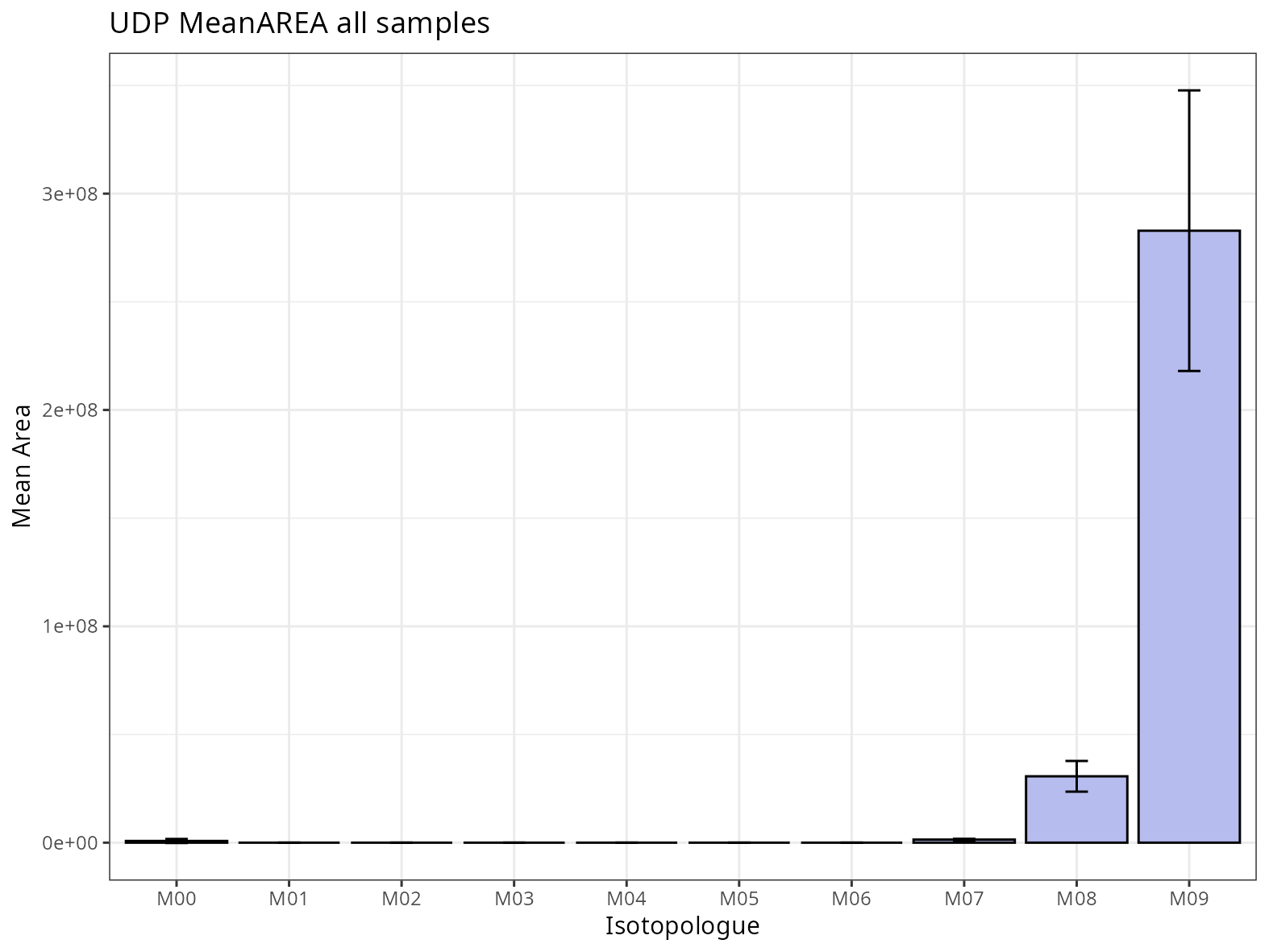

### AREA_SN_UDPAcGlcN.png

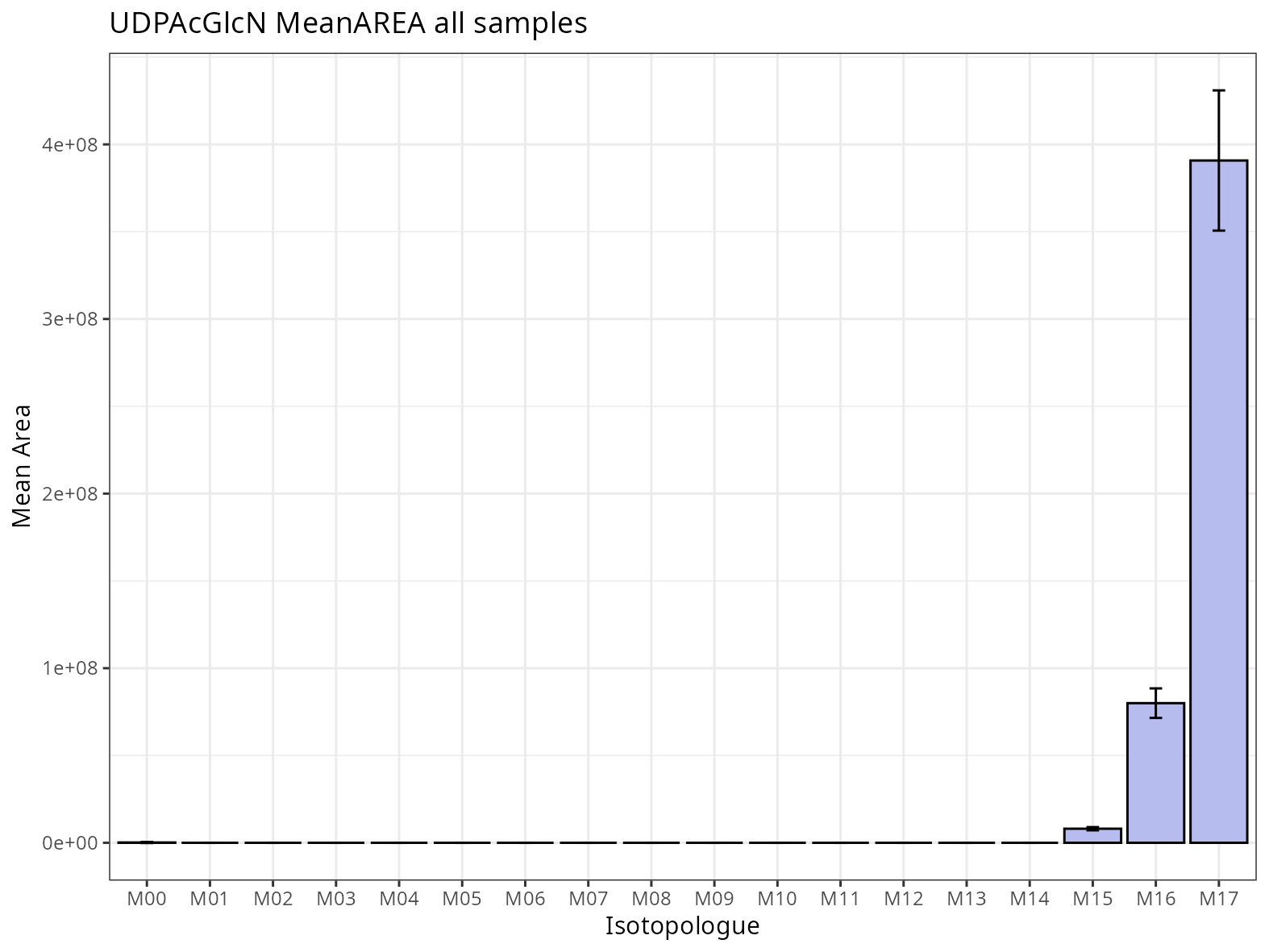

### AREA_SN_UDPGlc.png

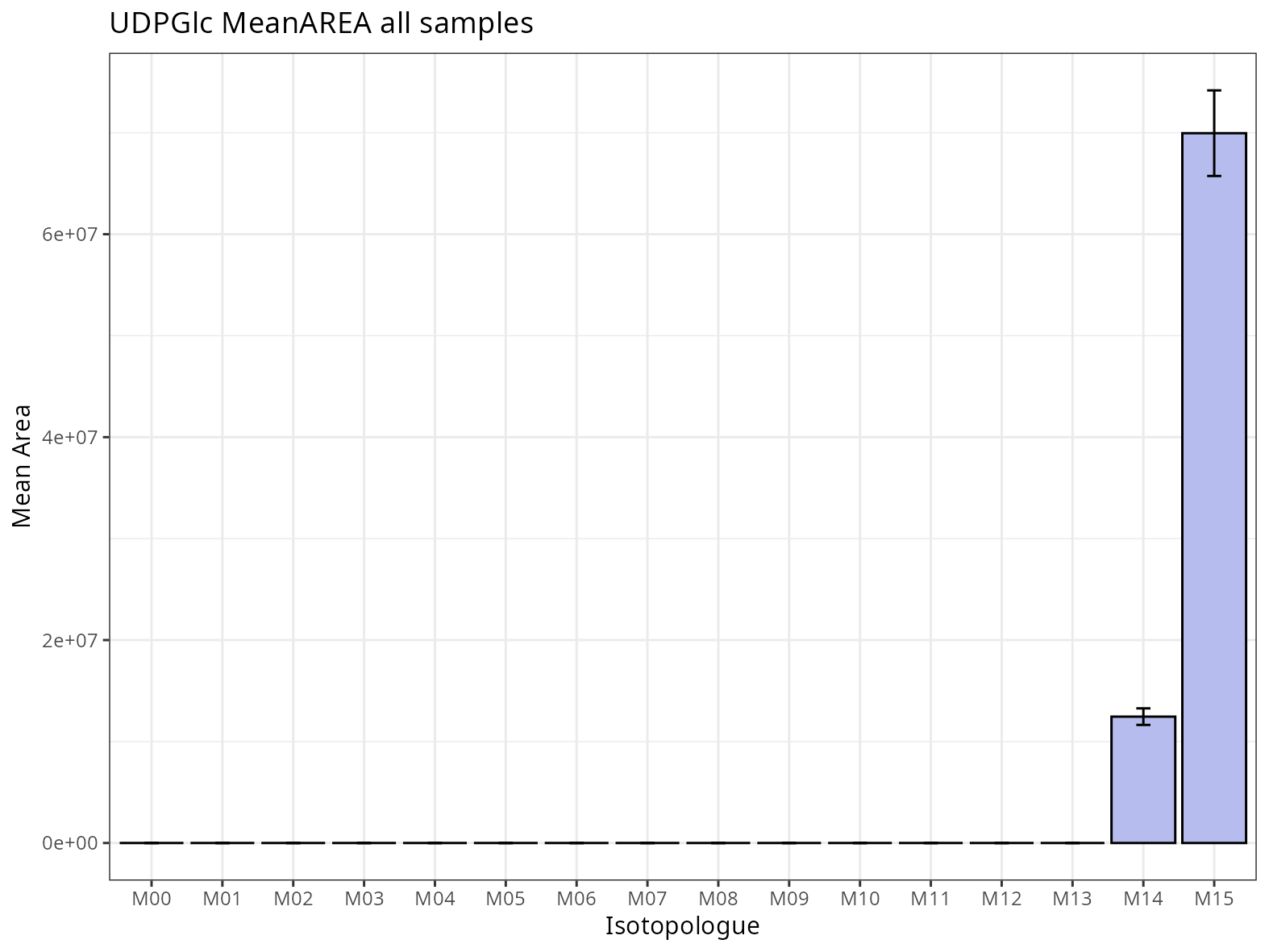

### AREA_SN_UMP.png

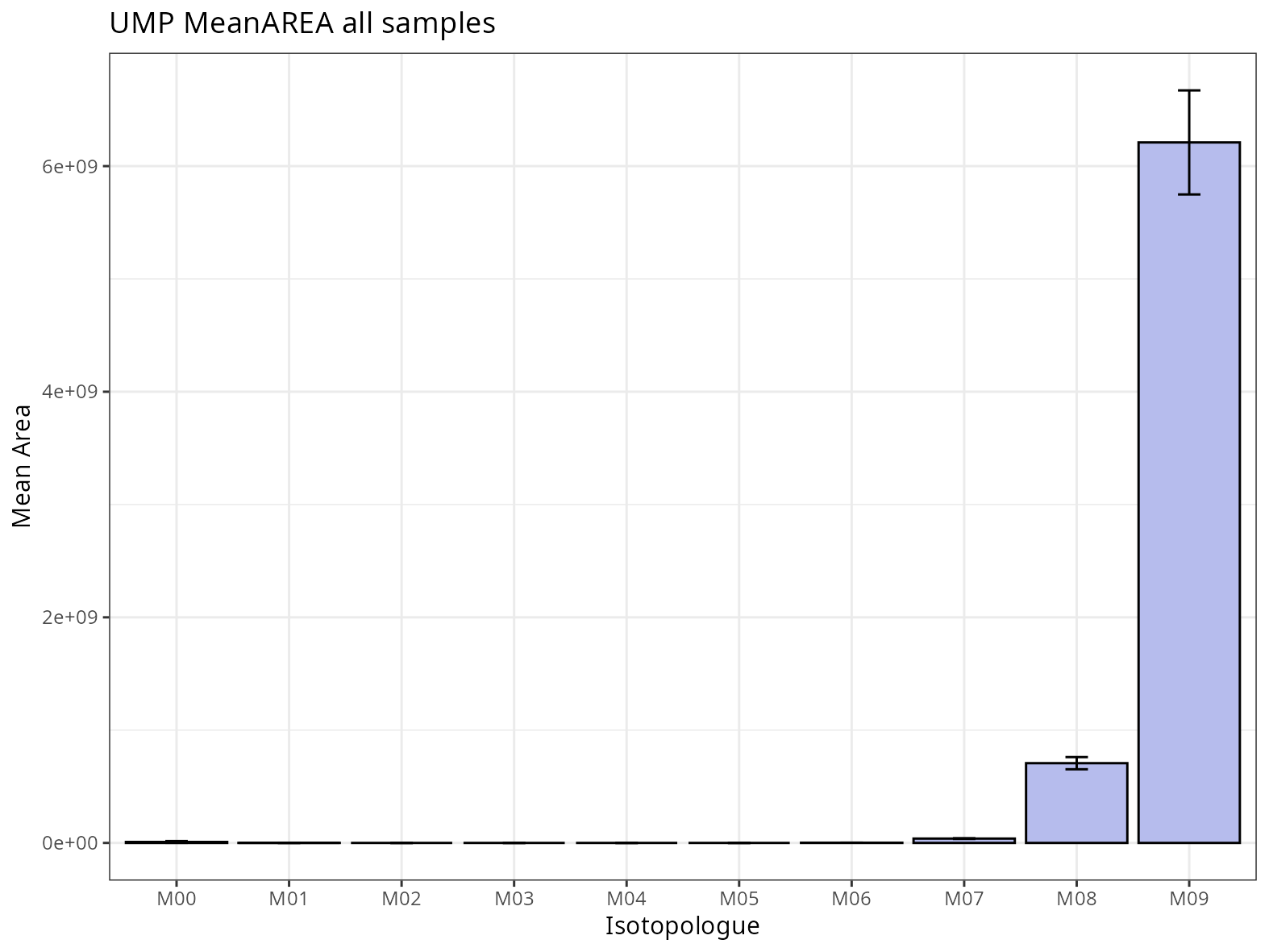

### AREA_SN_Uridine.png

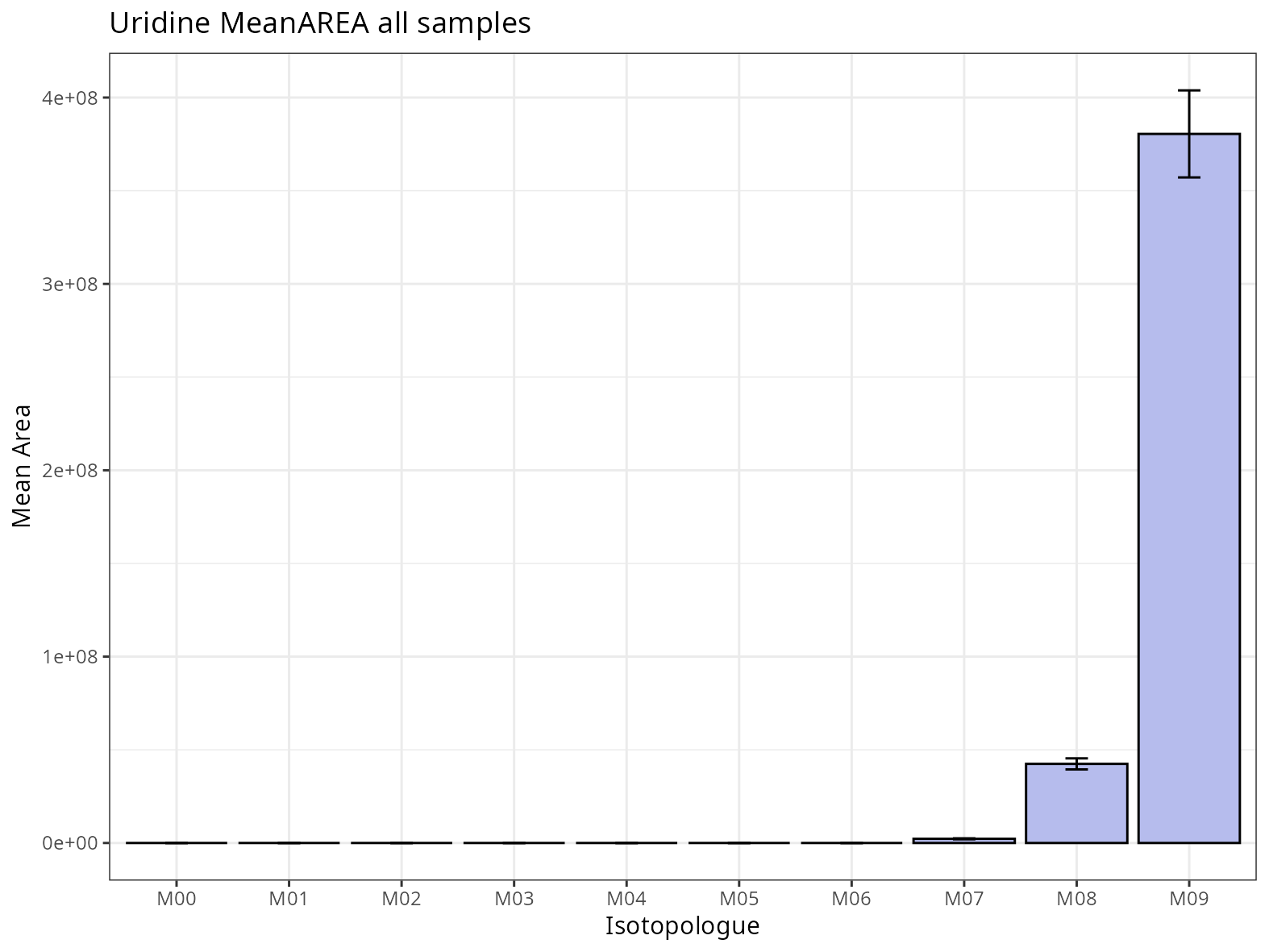

### AREA_SN_UTP.png

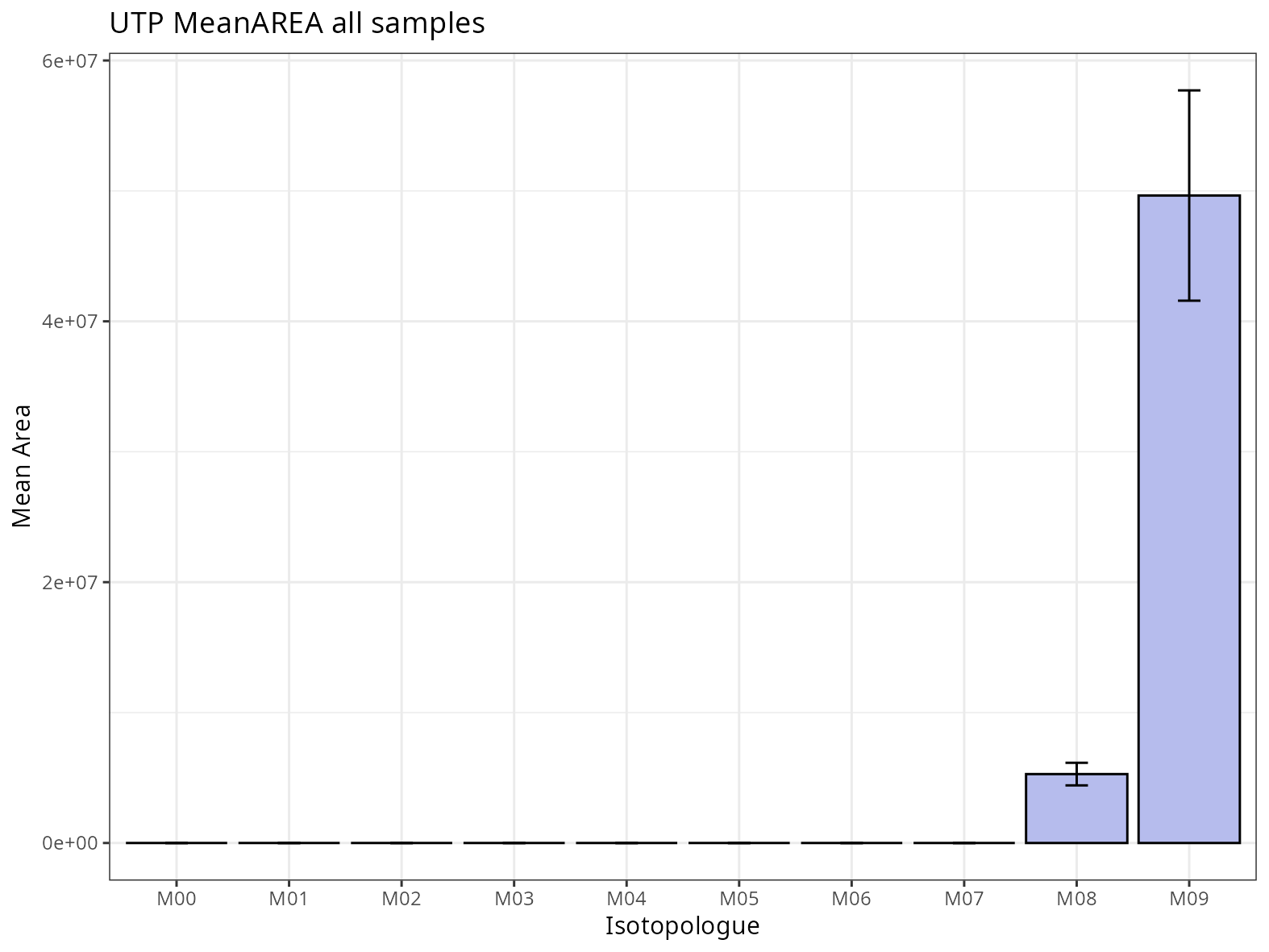

### barplot_Area.png

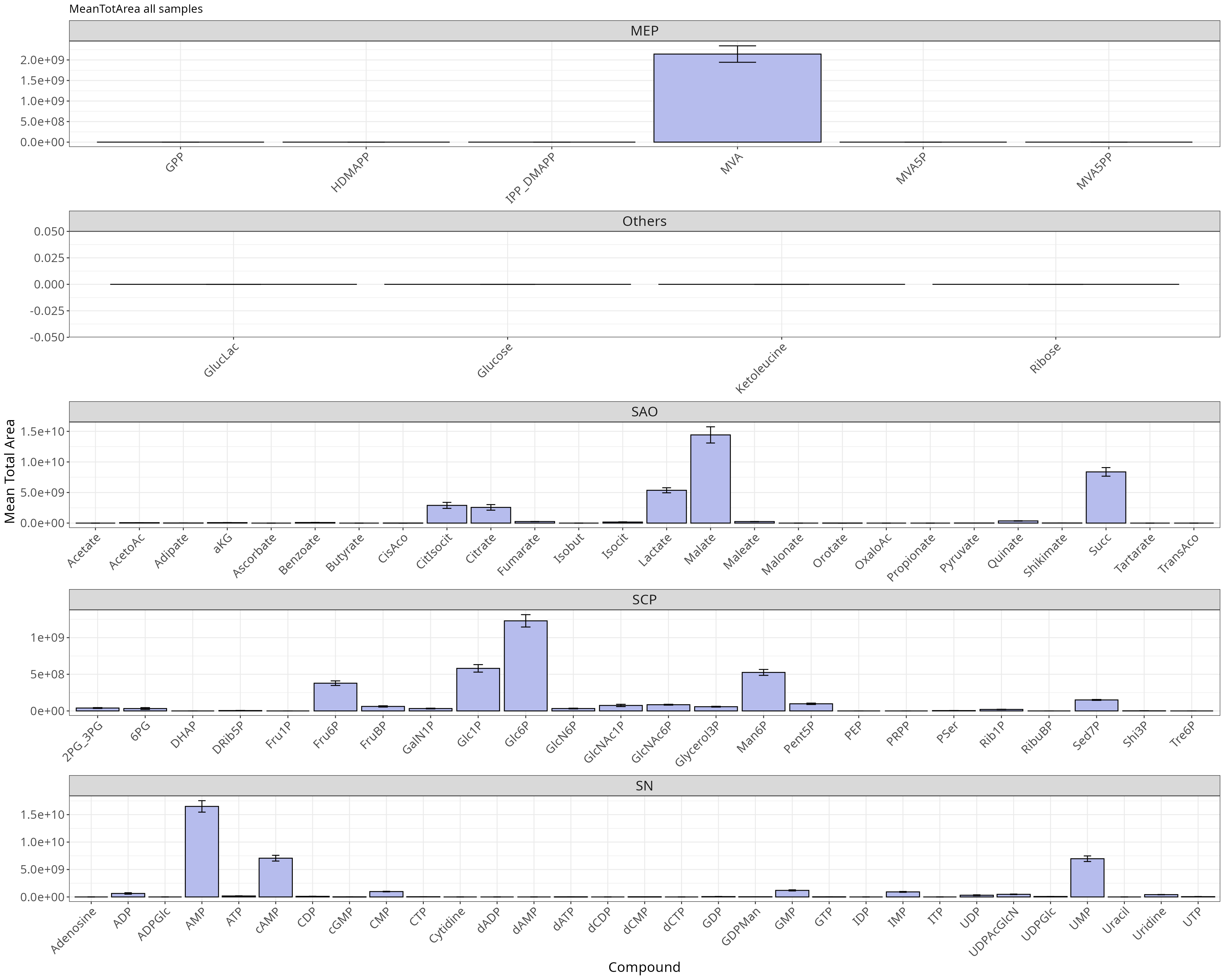

### barplot_EnrC13.png

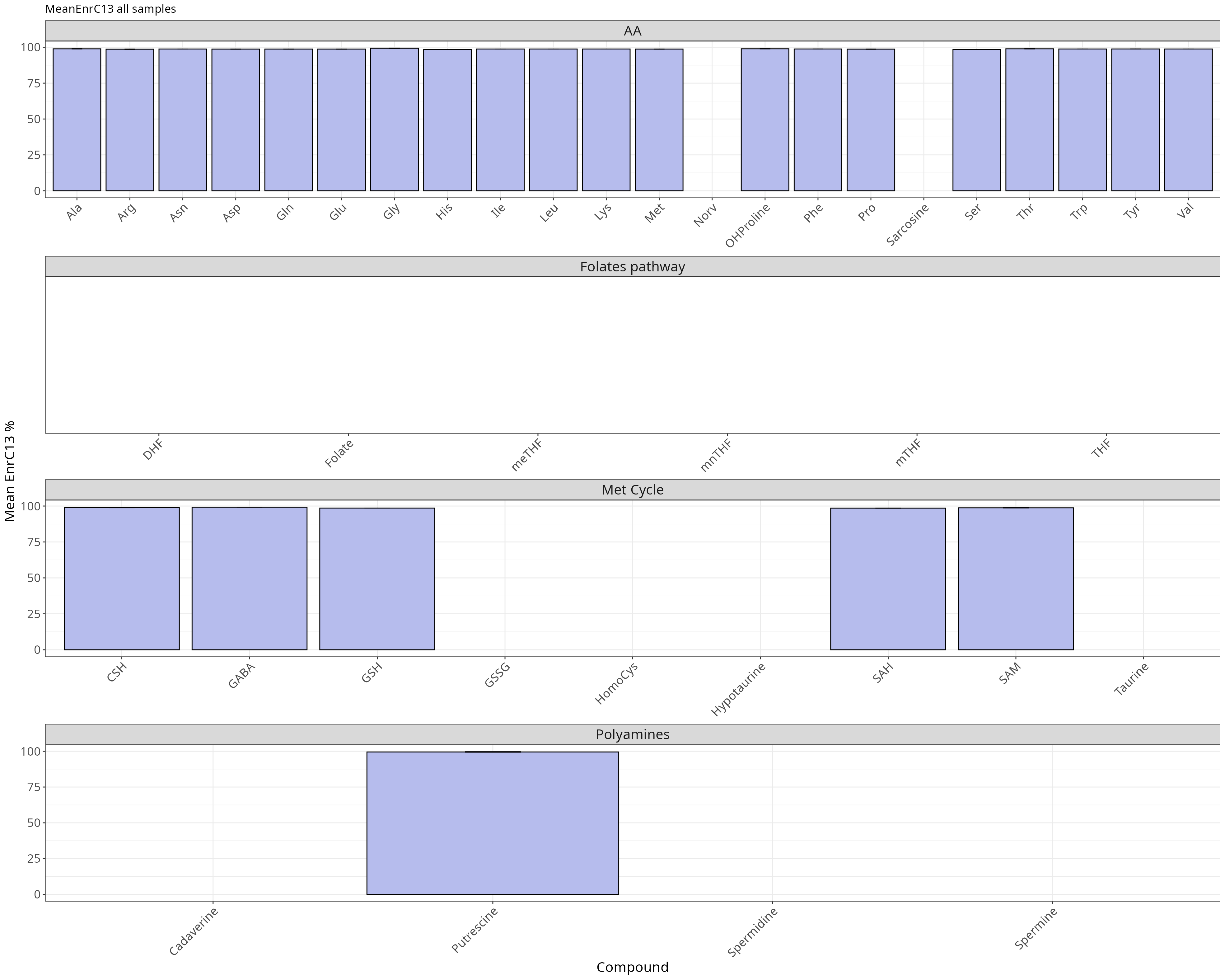

### CID_AA_Arg.png

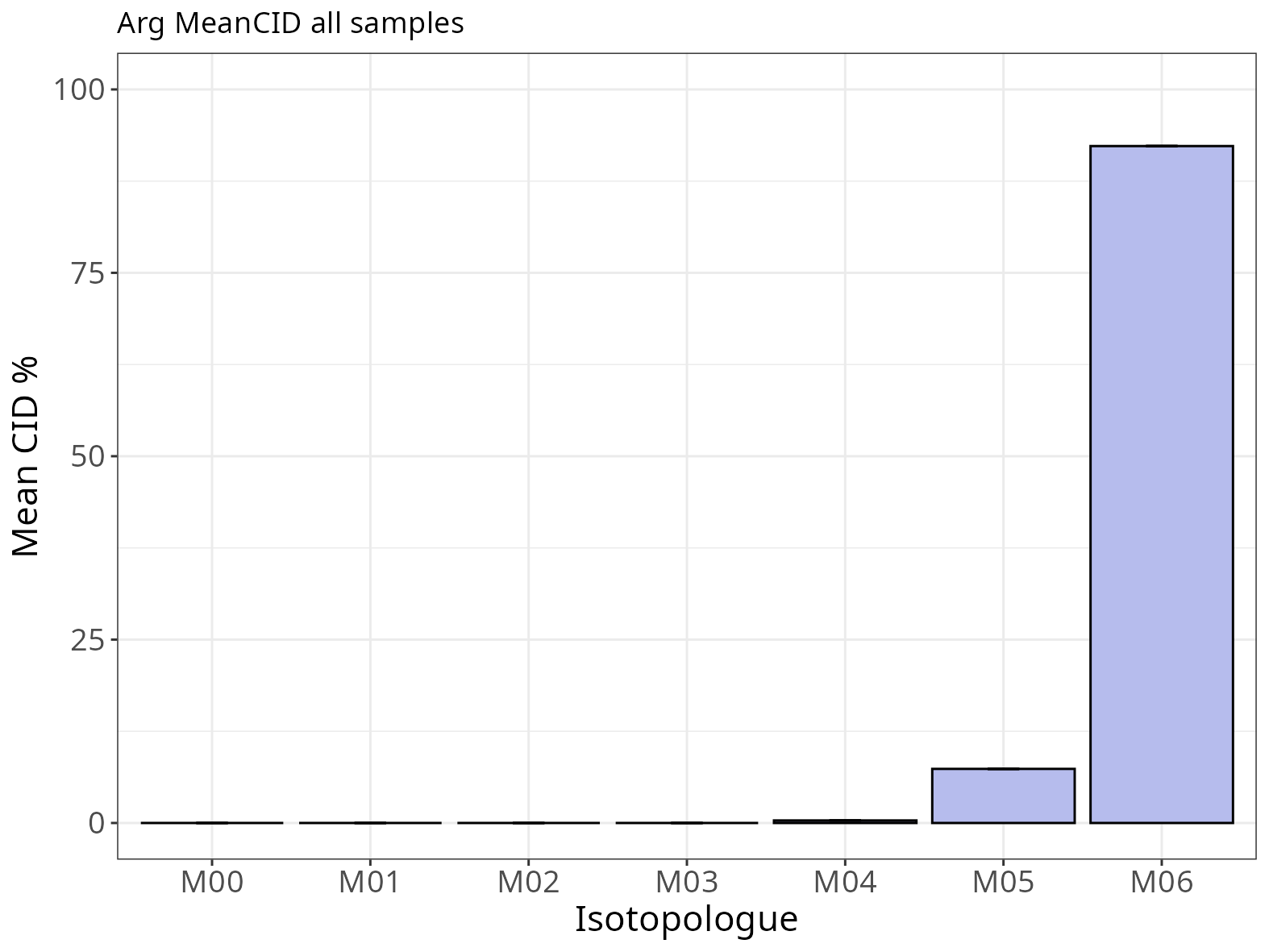

### CID_AA_Asn.png

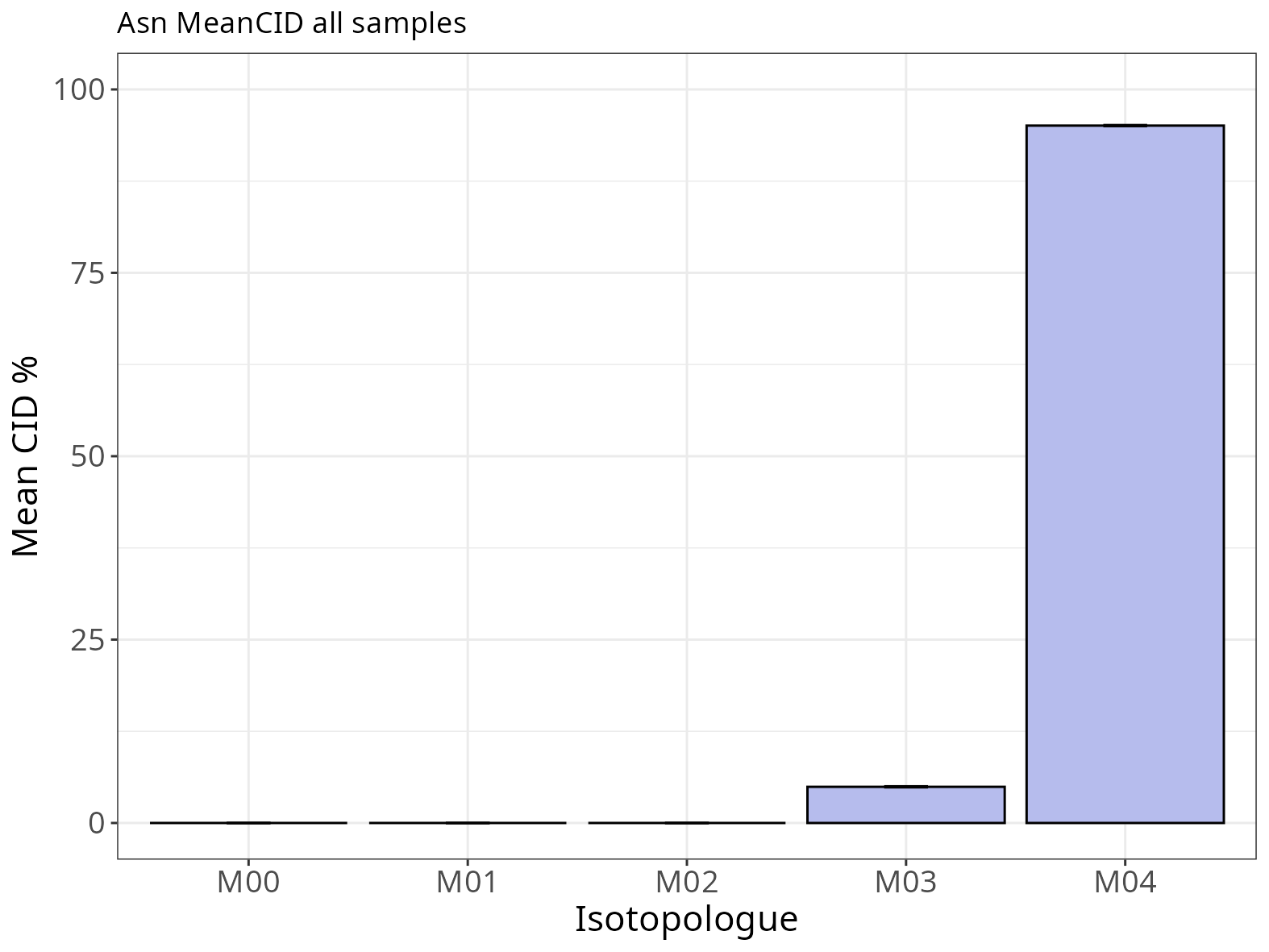

### CID_AA_Asp.png

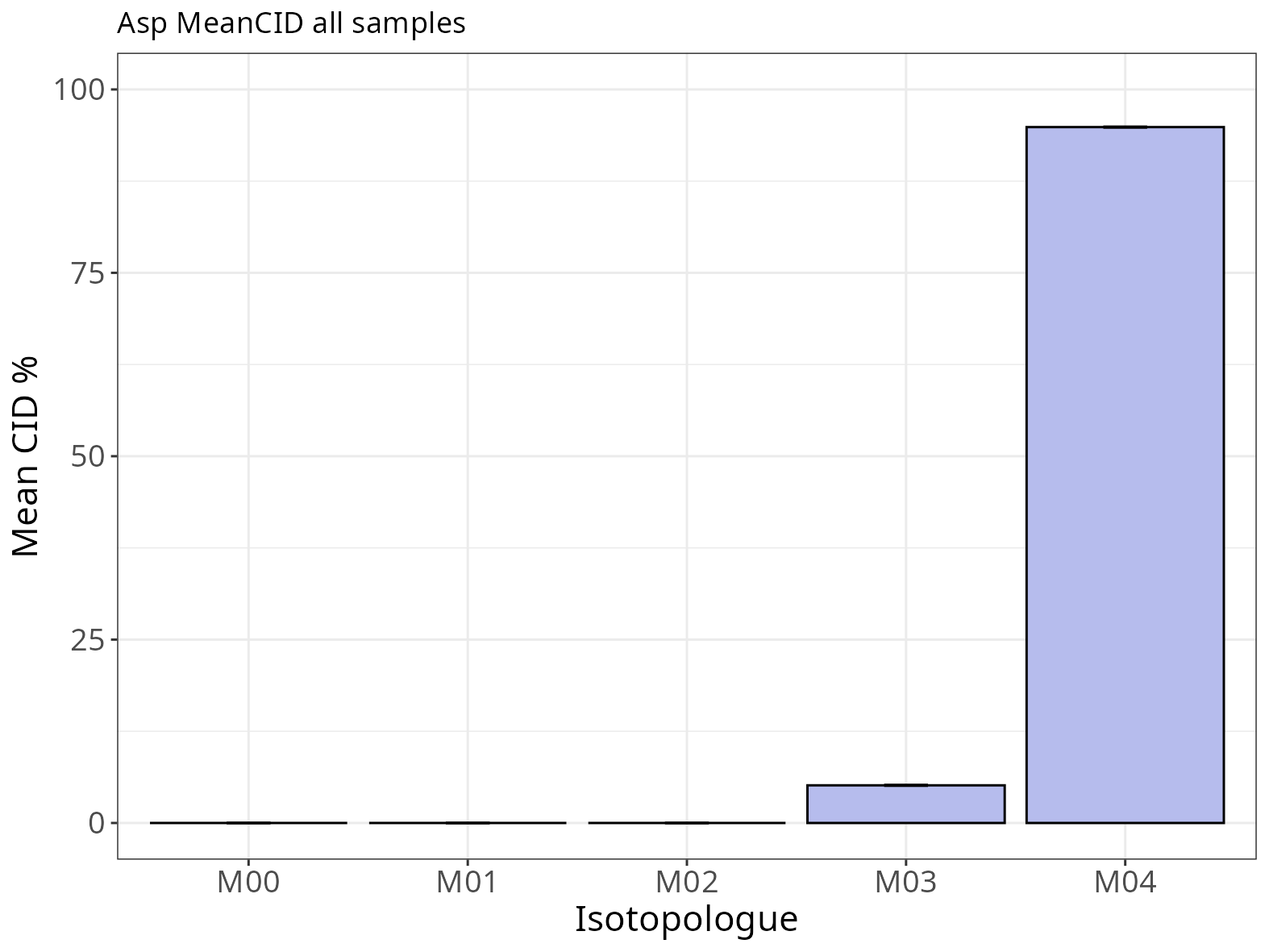

### CID_AA_Gln.png

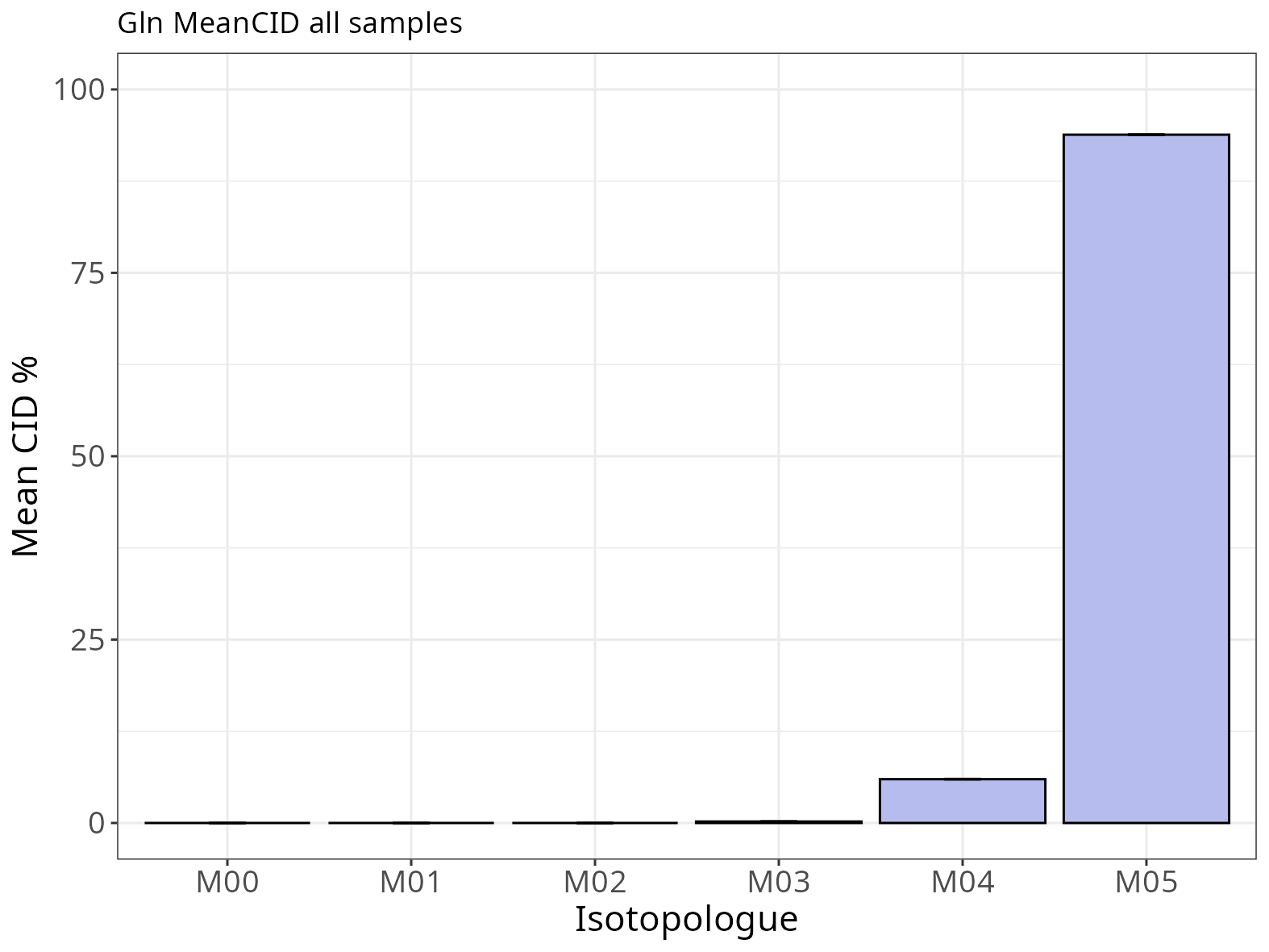

### CID_AA_Gly.png

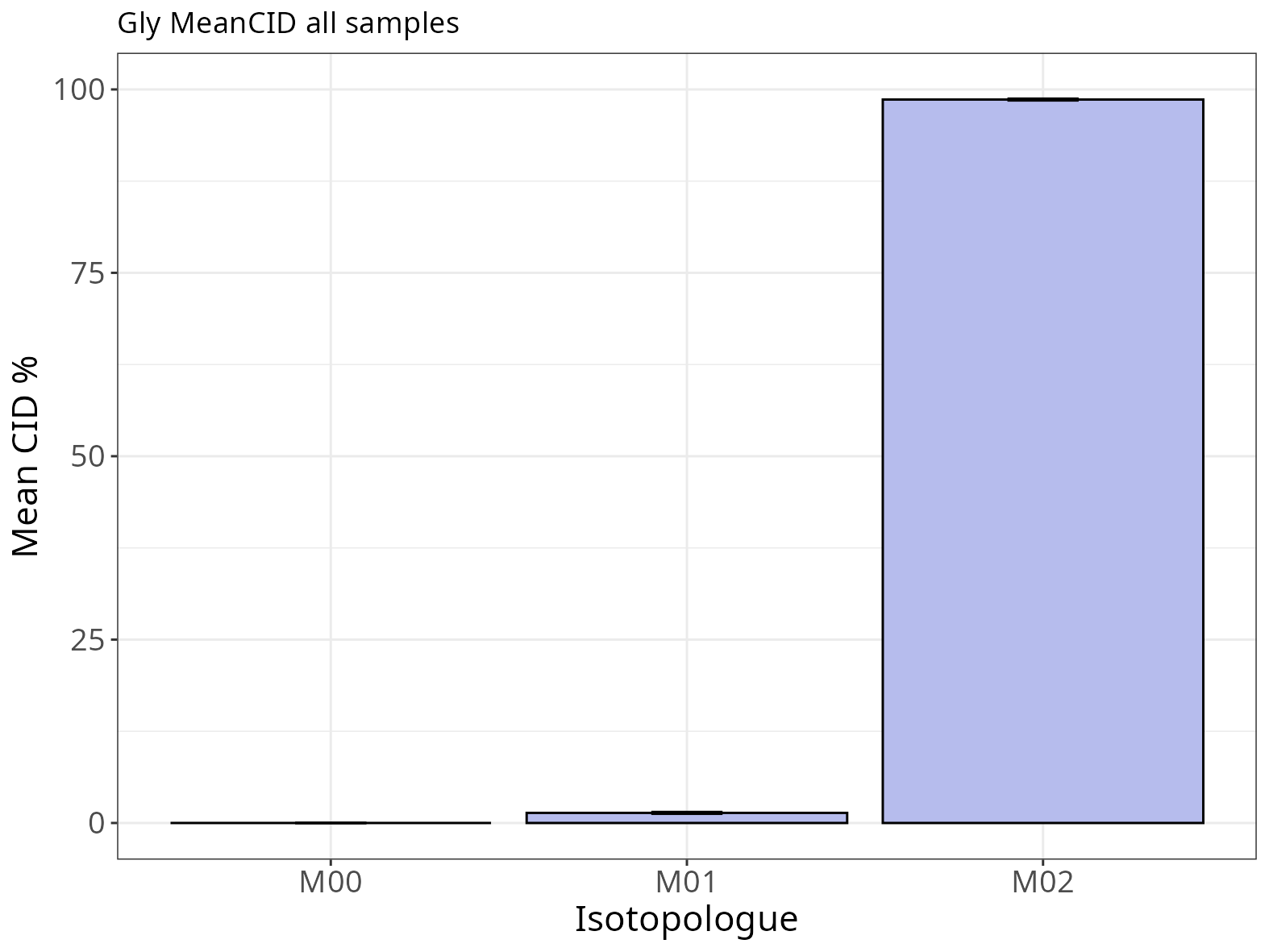

### CID_AA_His.png

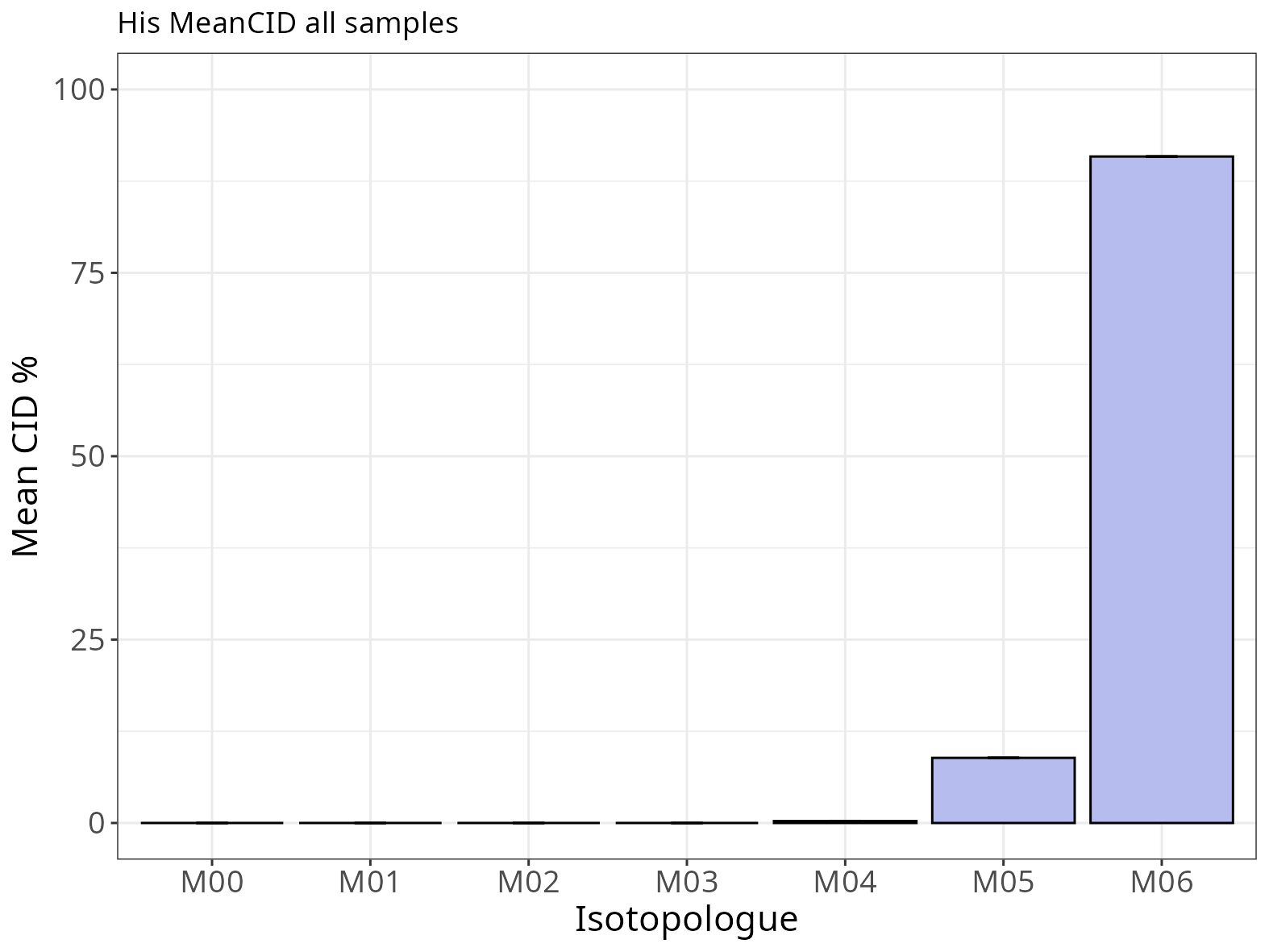

### CID_AA_Leu.png

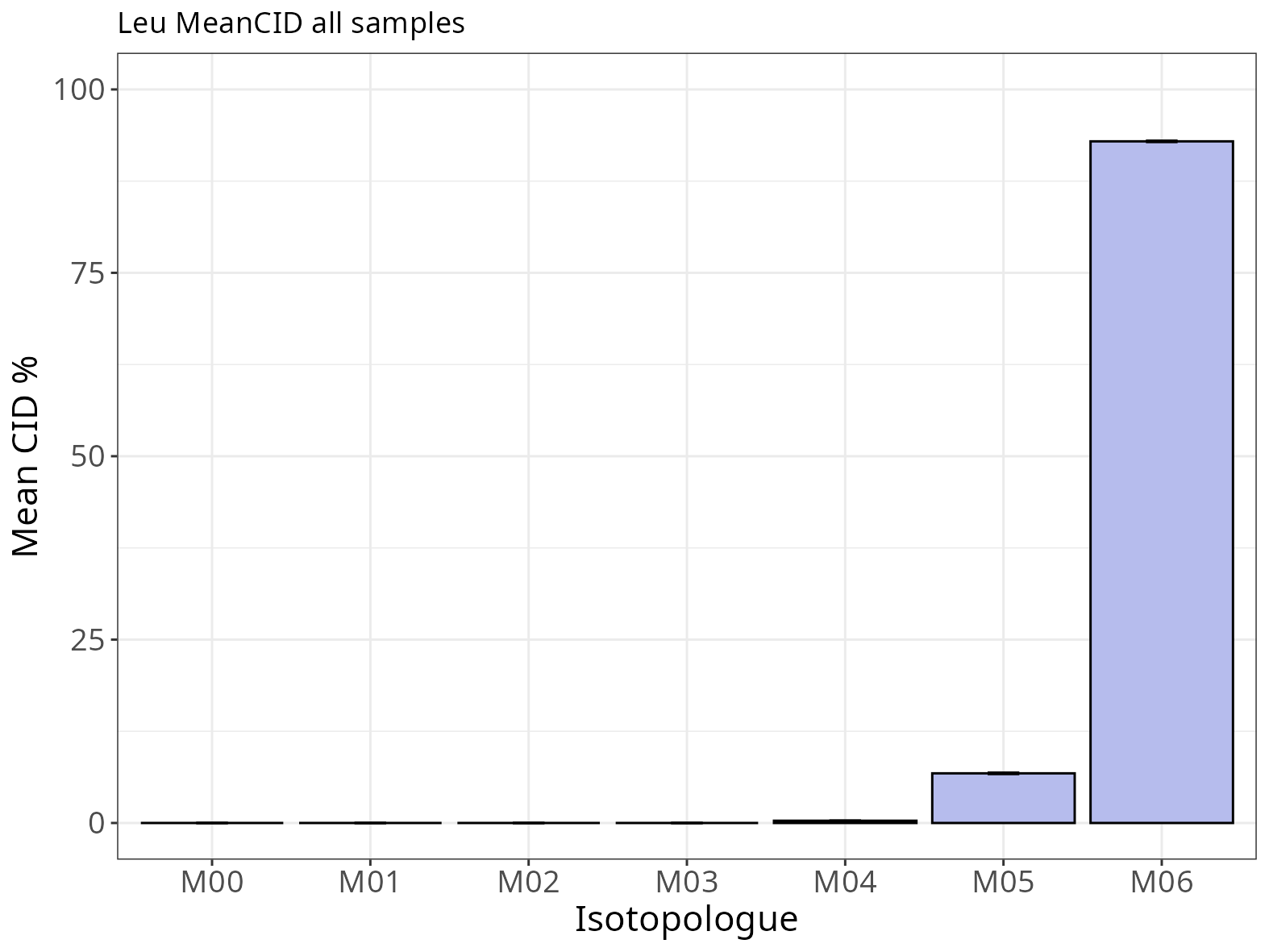

### CID_AA_Lys.png

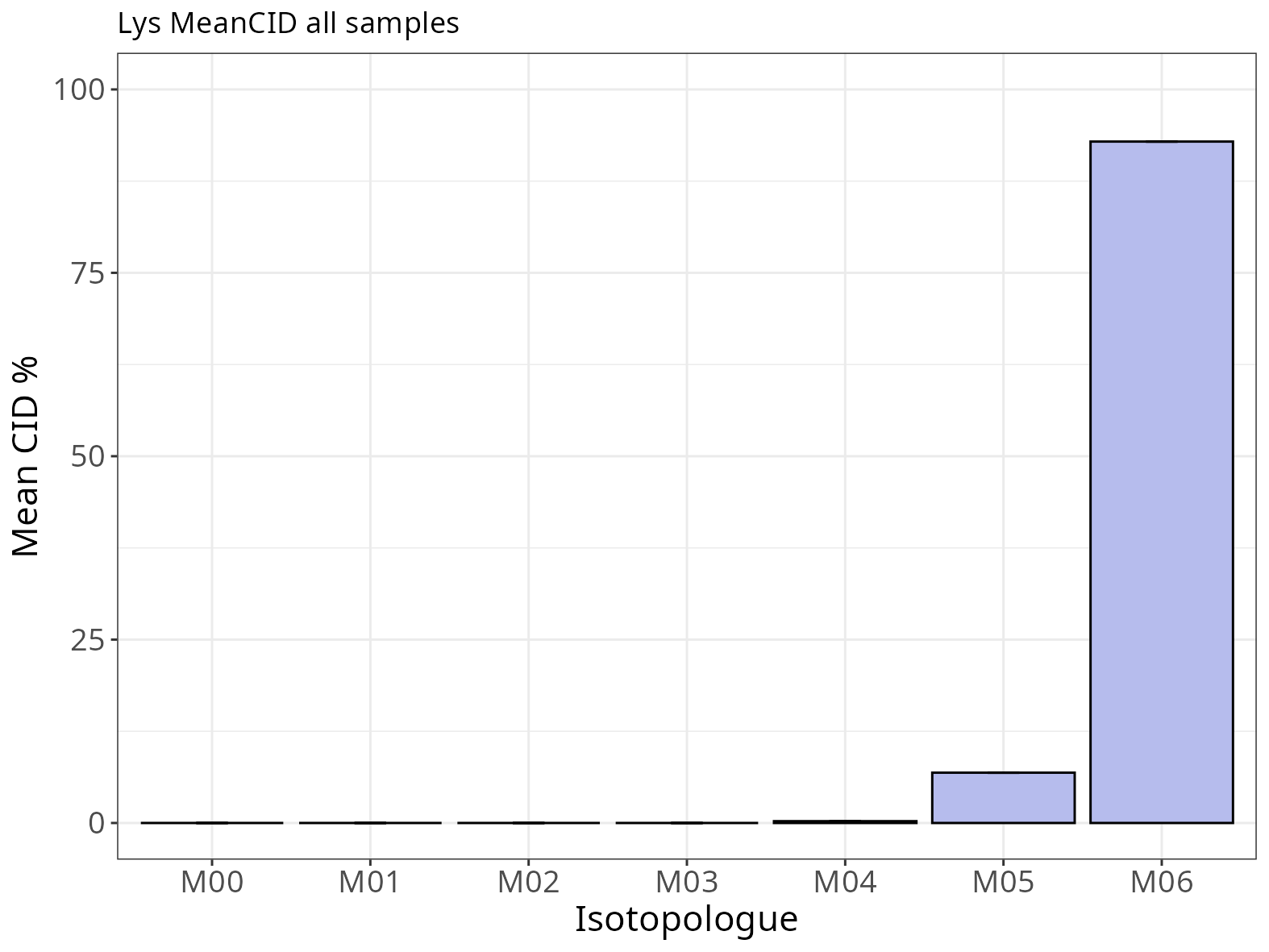

### CID_AA_Met.png

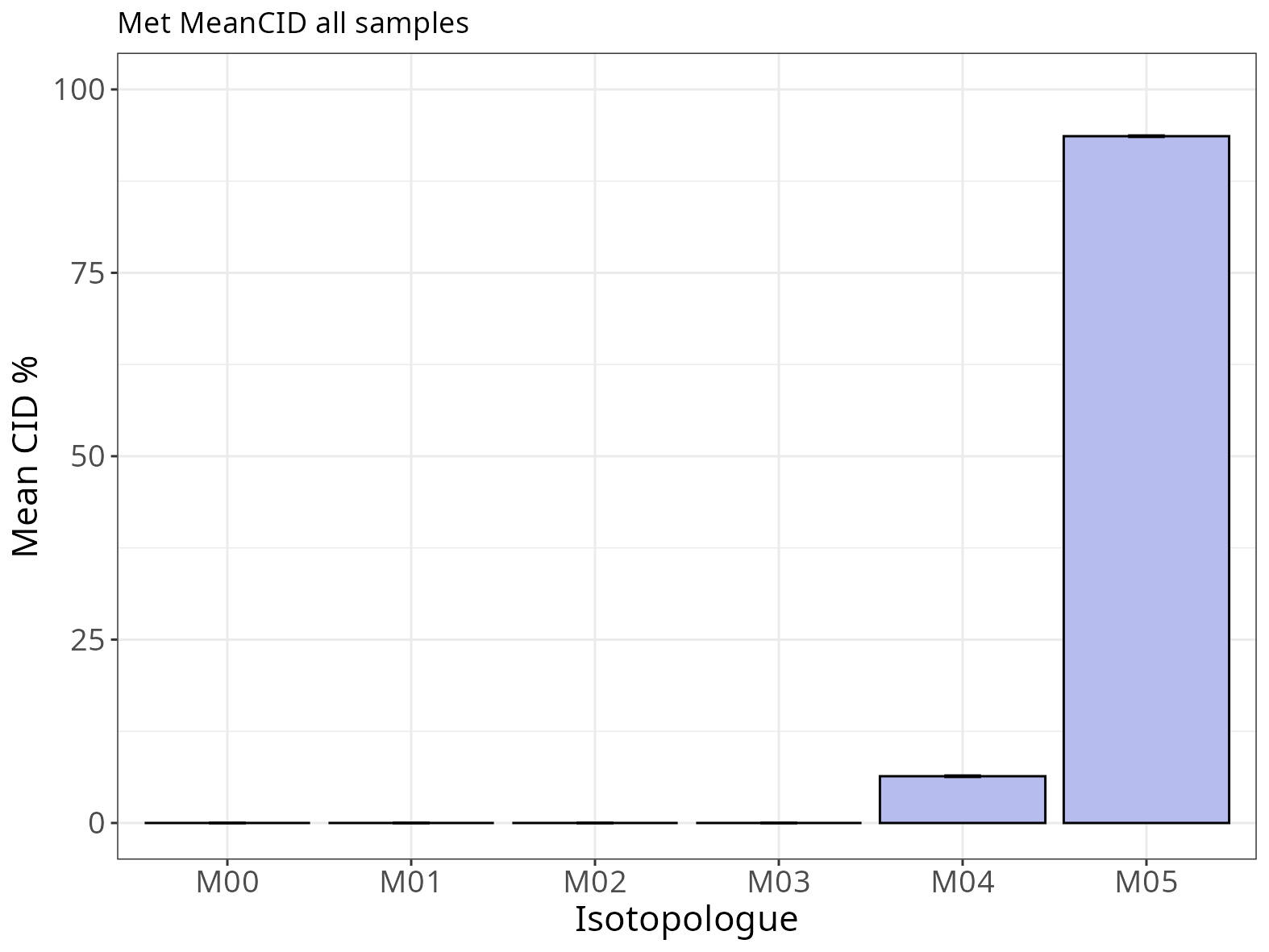

### CID_AA_Norv.png

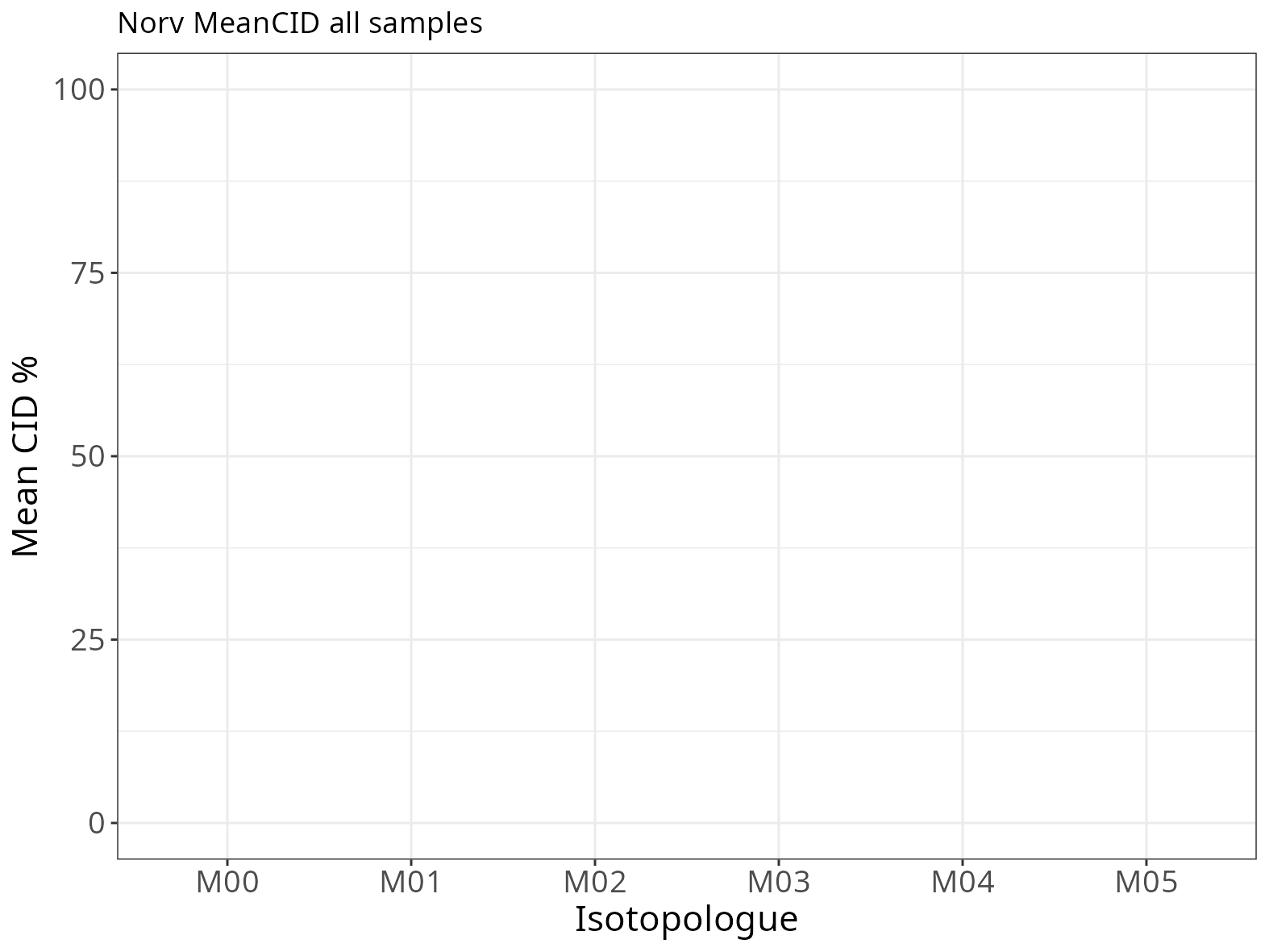

### CID_AA_OHProline.png

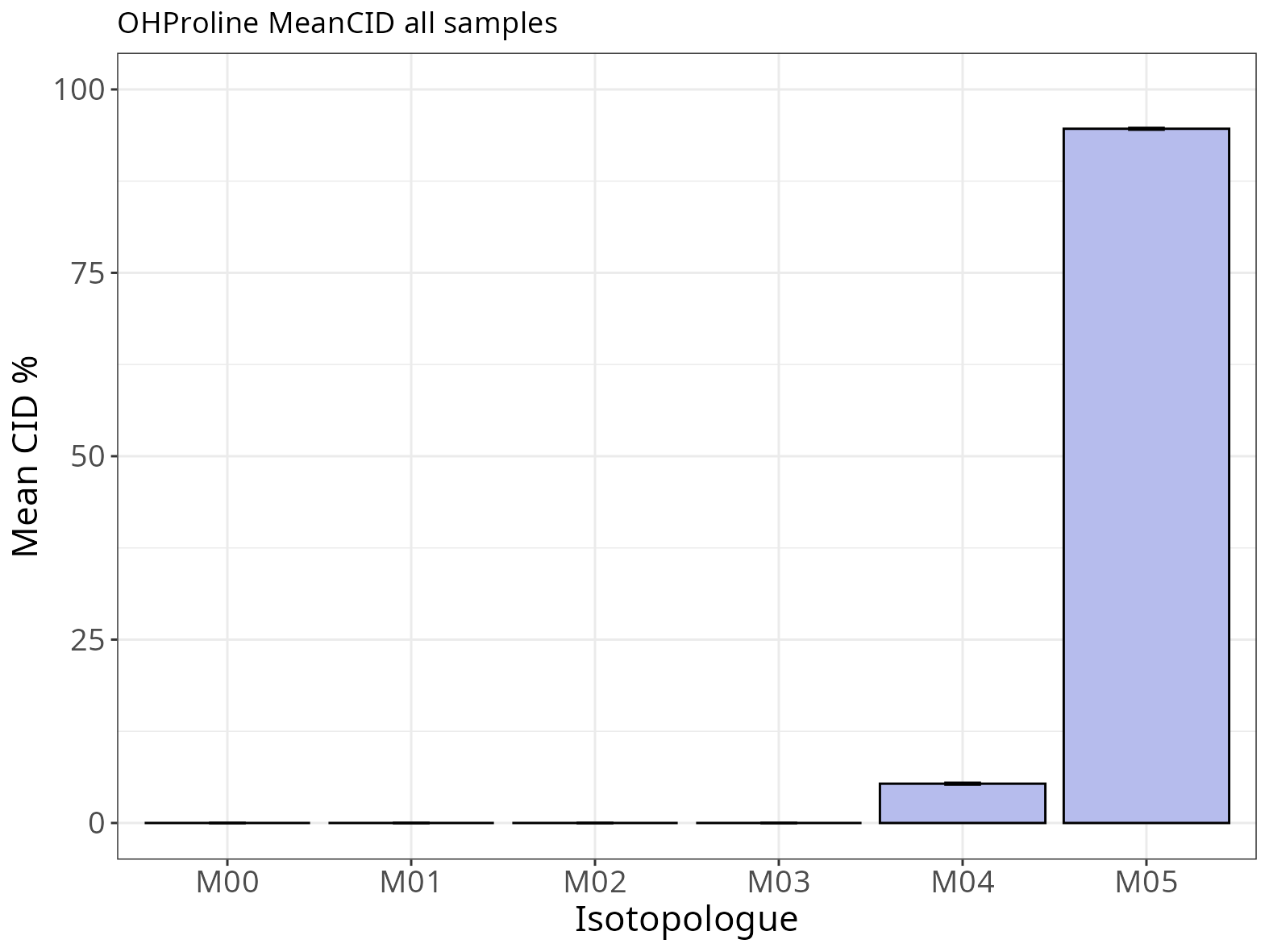

### CID_AA_Phe.png

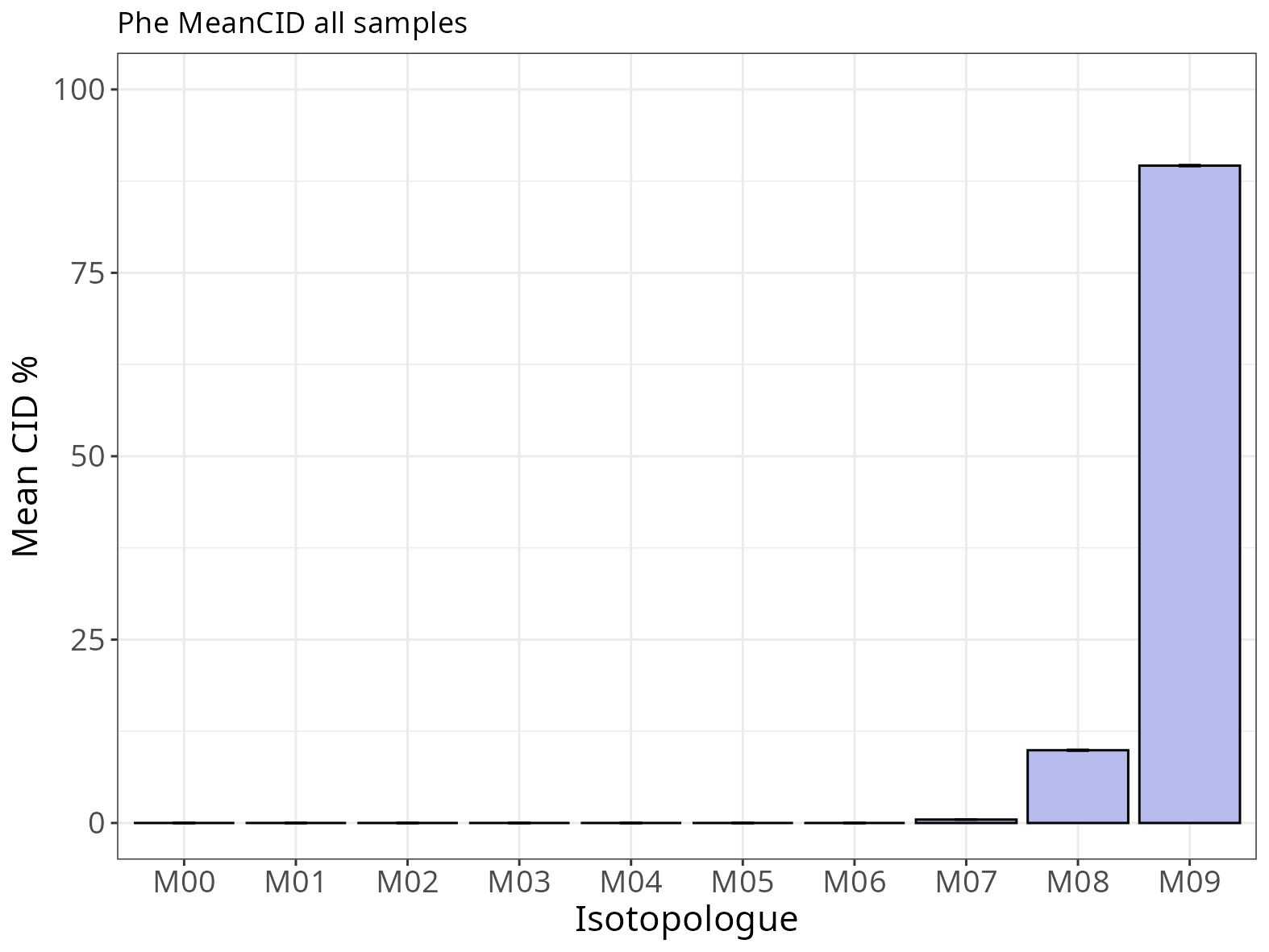

### CID_AA_Pro.png

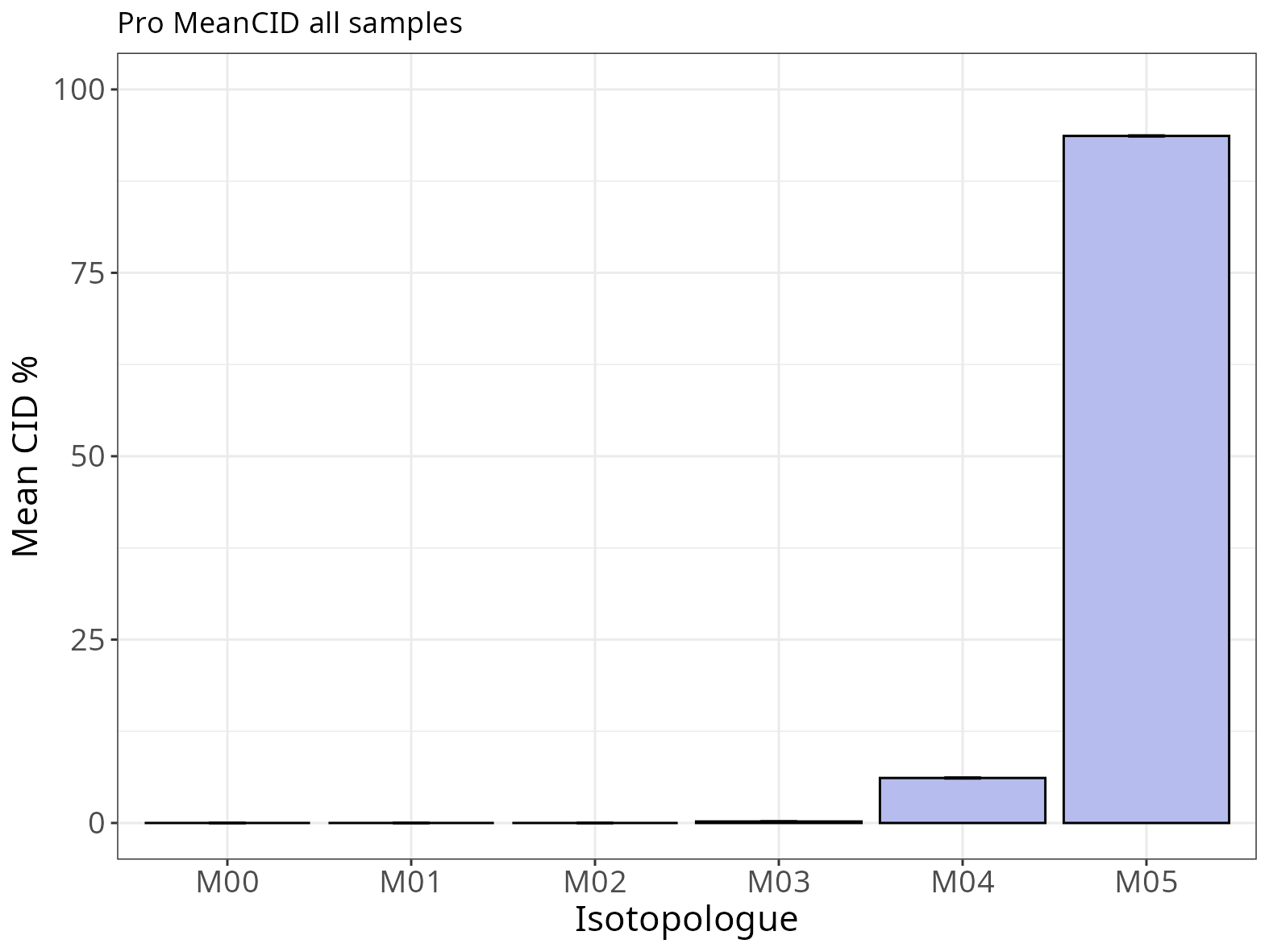

### CID_AA_Sarcosine.png

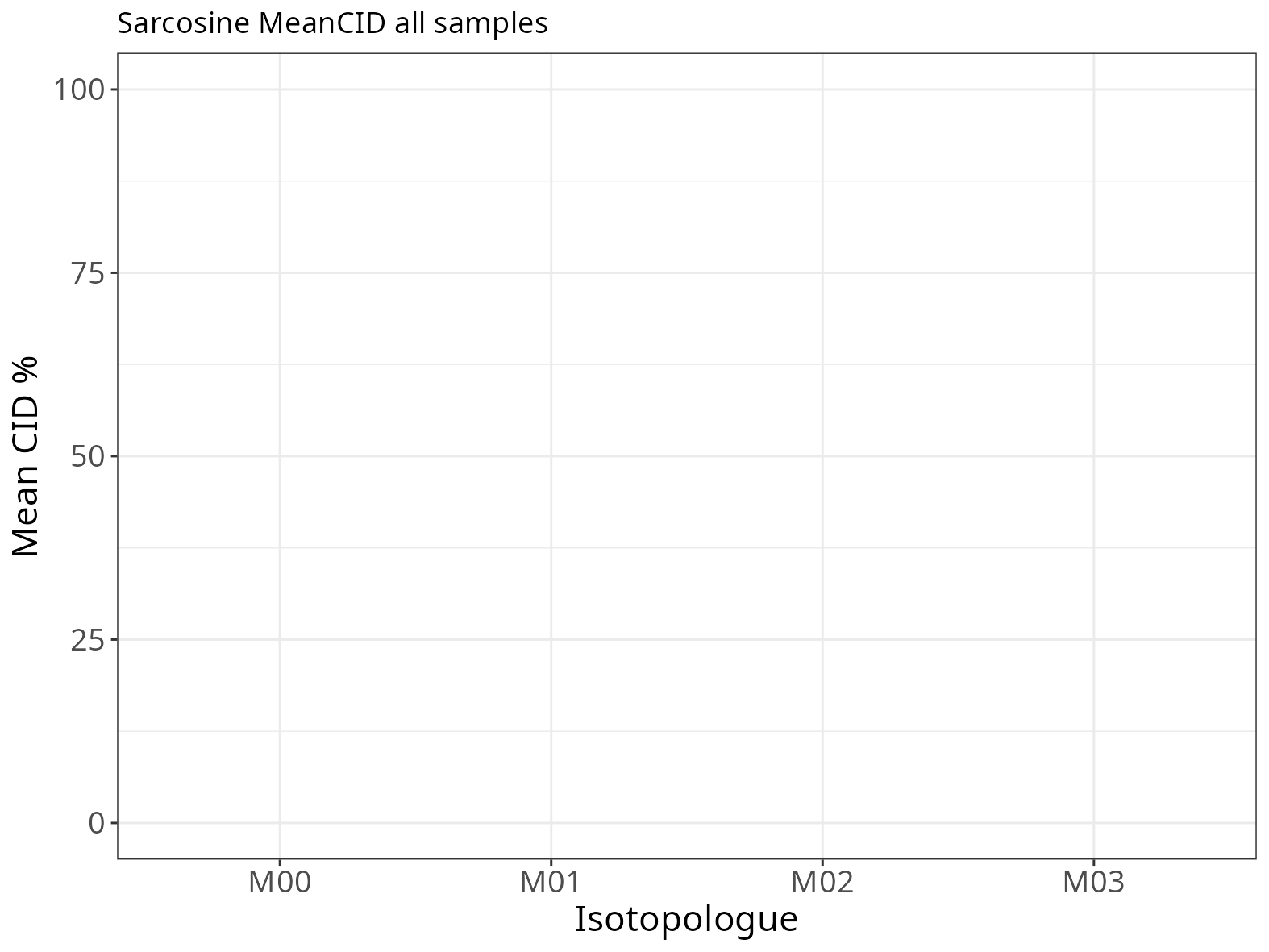

### CID_AA_Ser.png

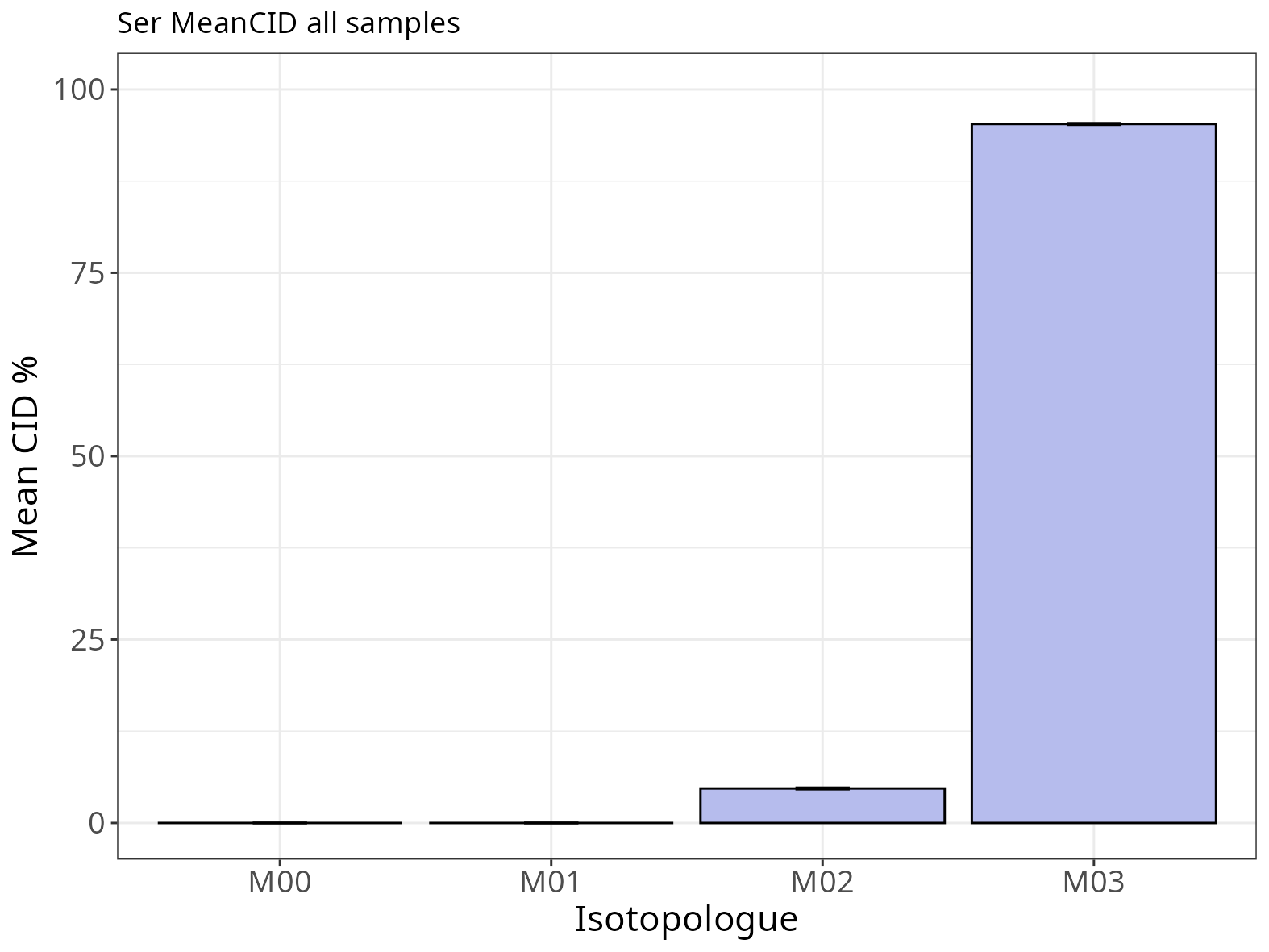

### CID_AA_Thr.png

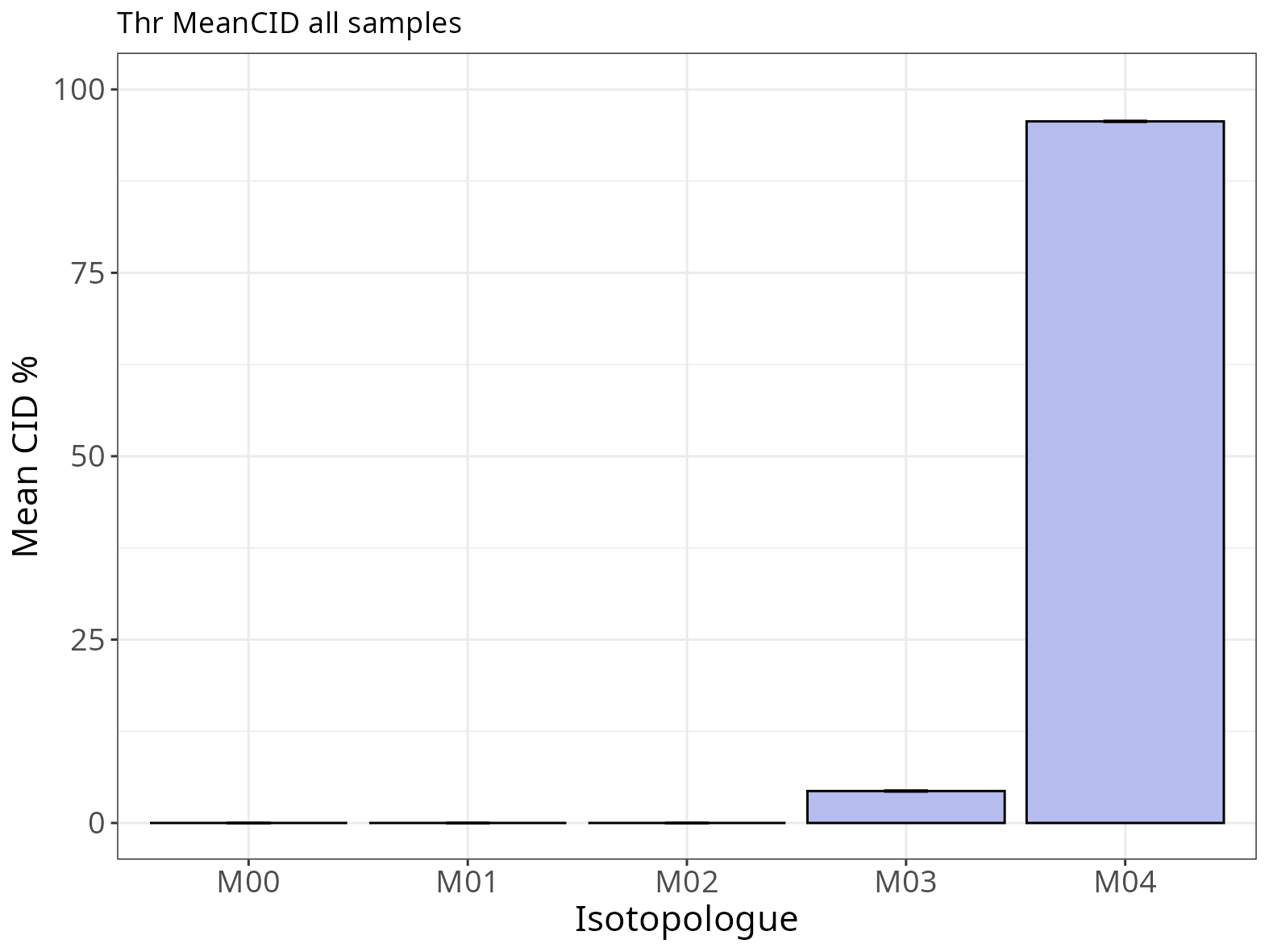

### CID_AA_Trp.png

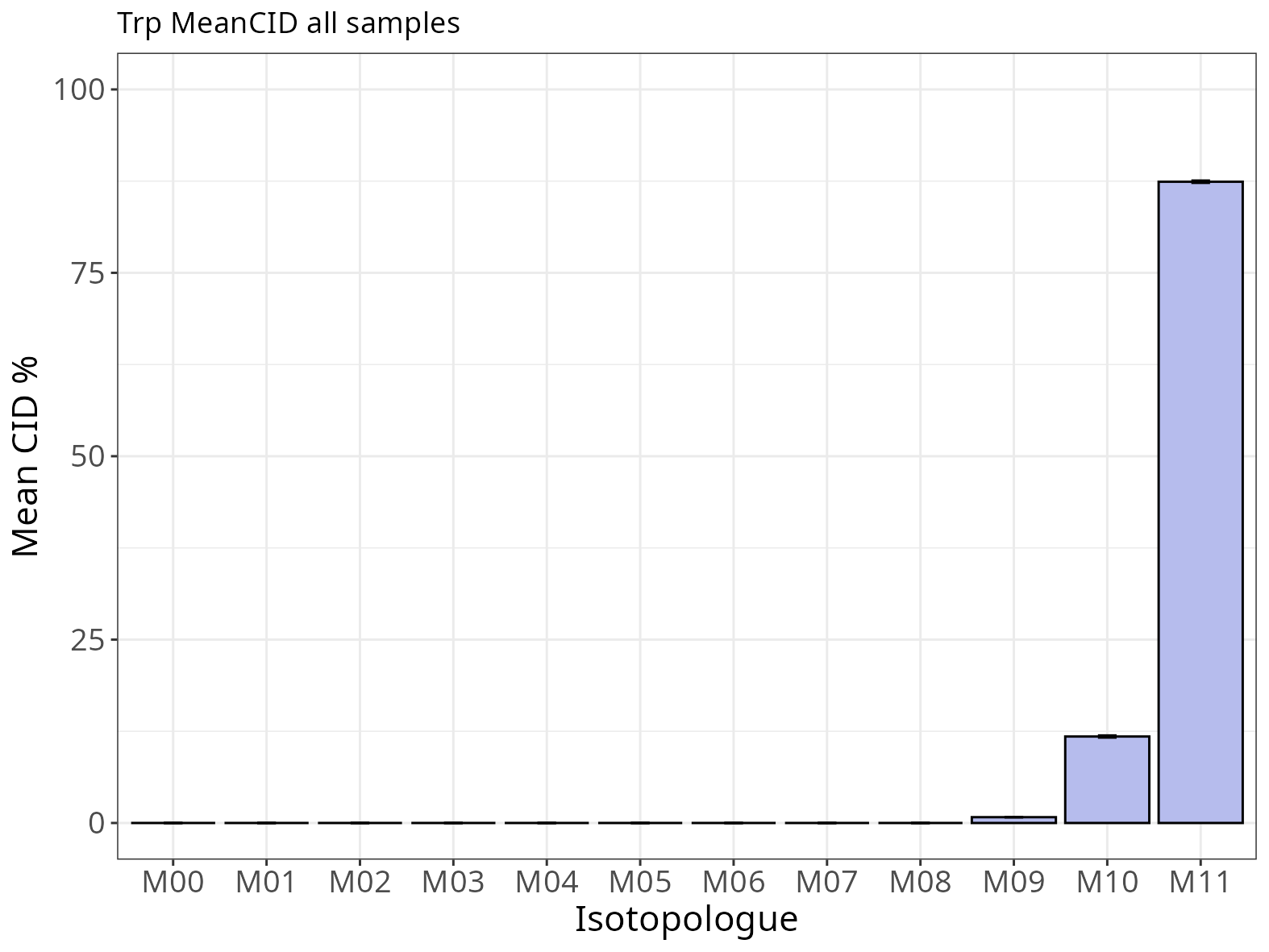

### CID_AA_Val.png

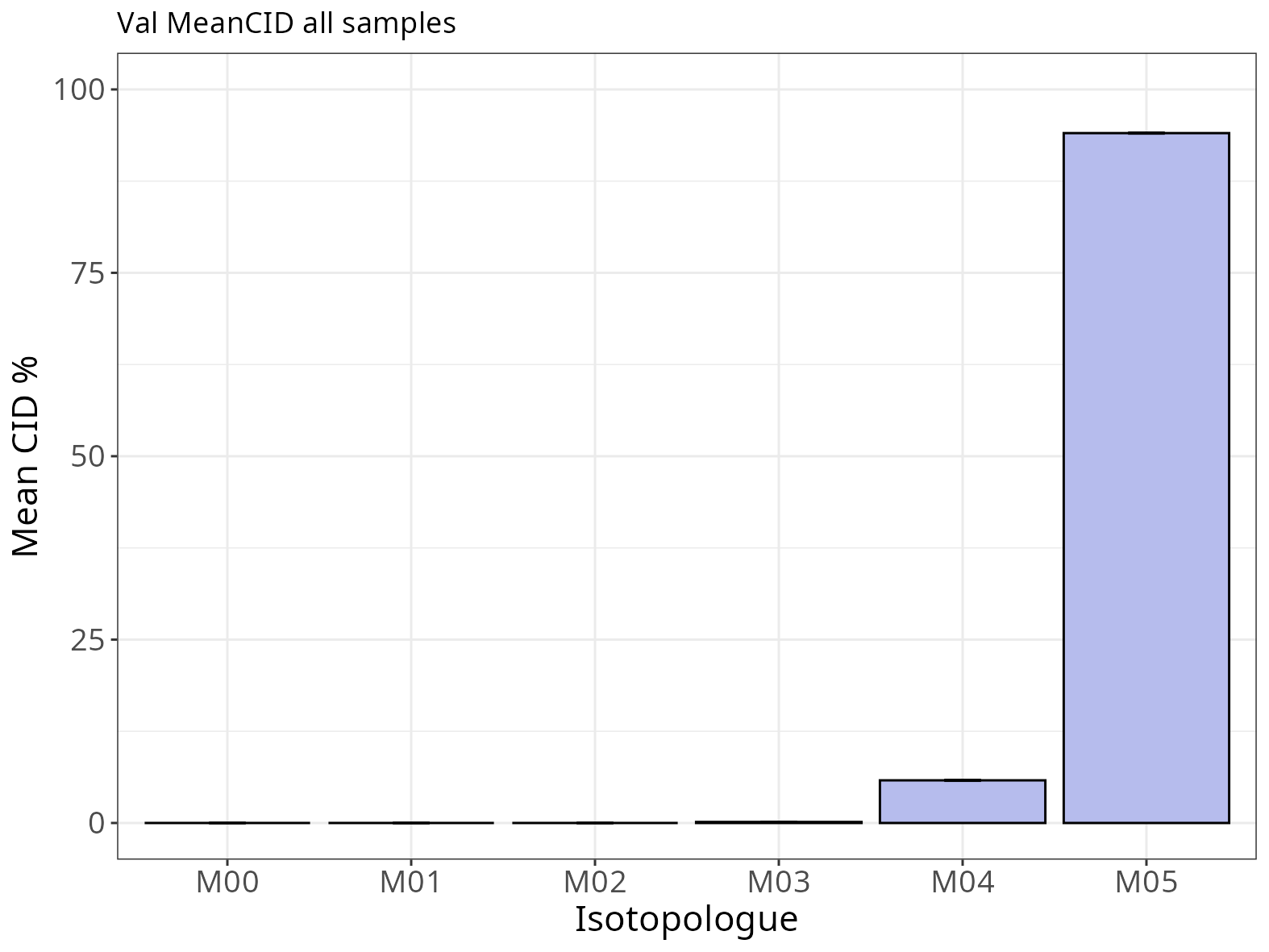

### CID_Folates pathway_DHF.png

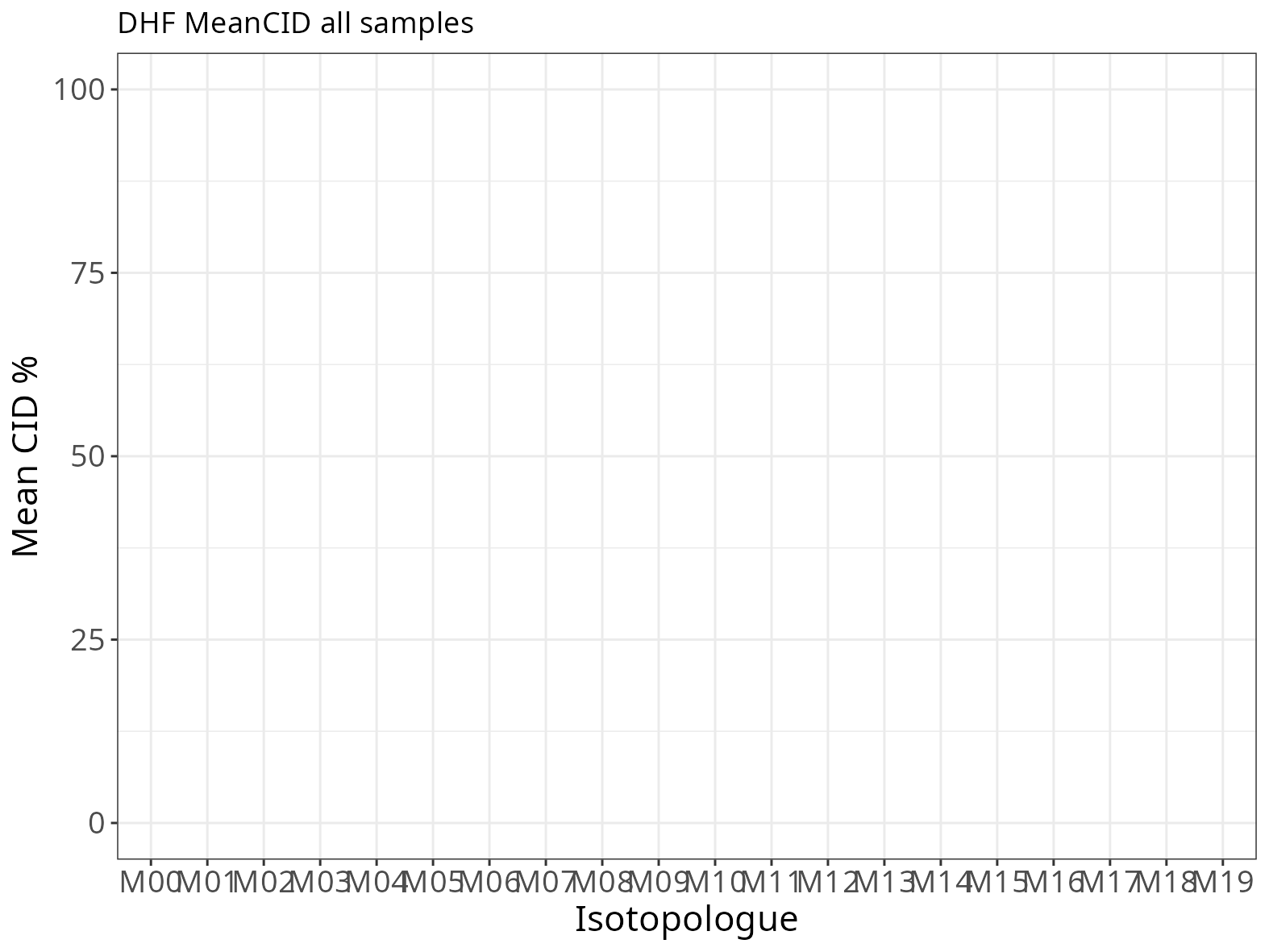

### CID_Folates pathway_Folate.png

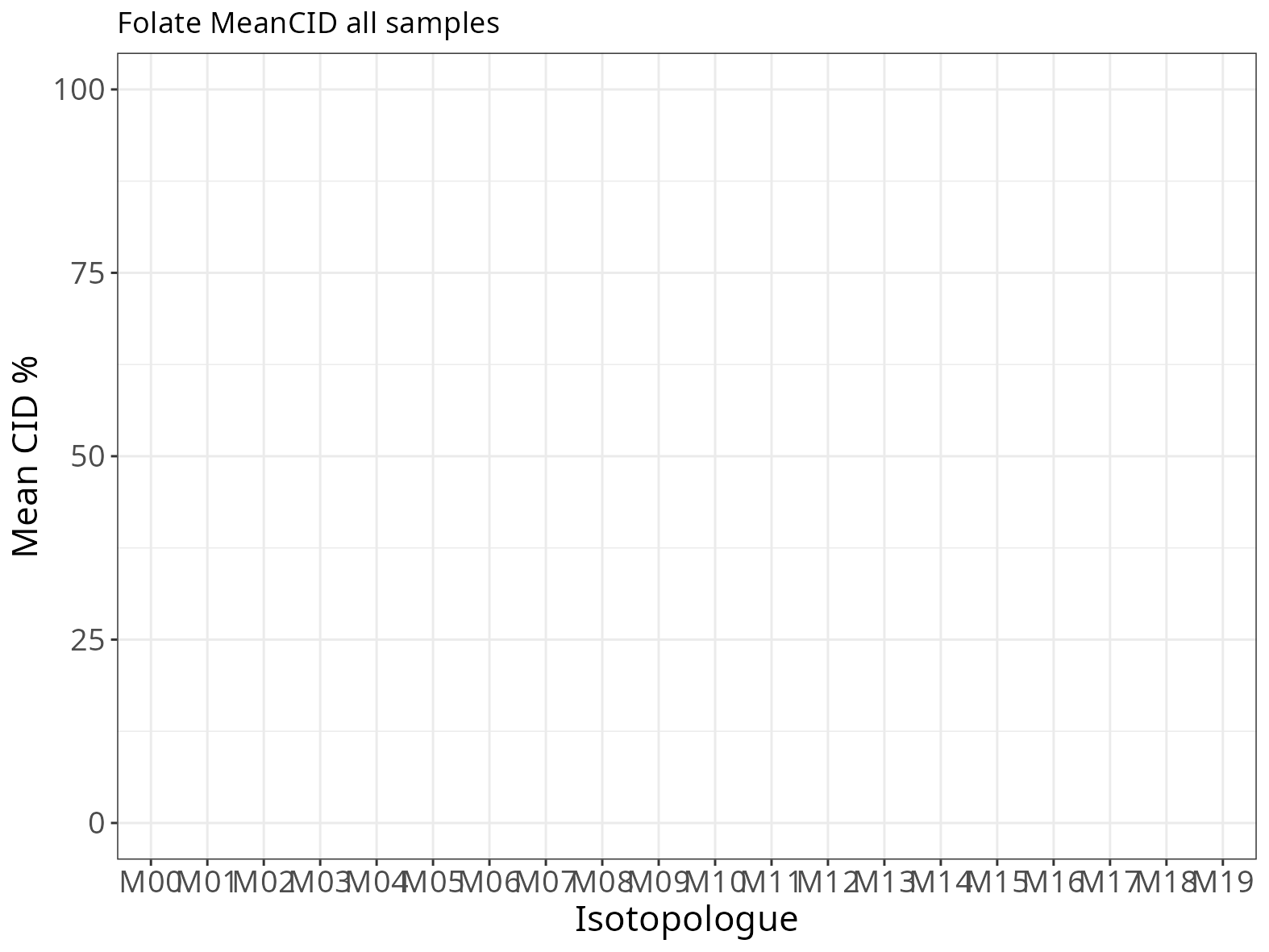

### CID_Folates pathway_meTHF.png

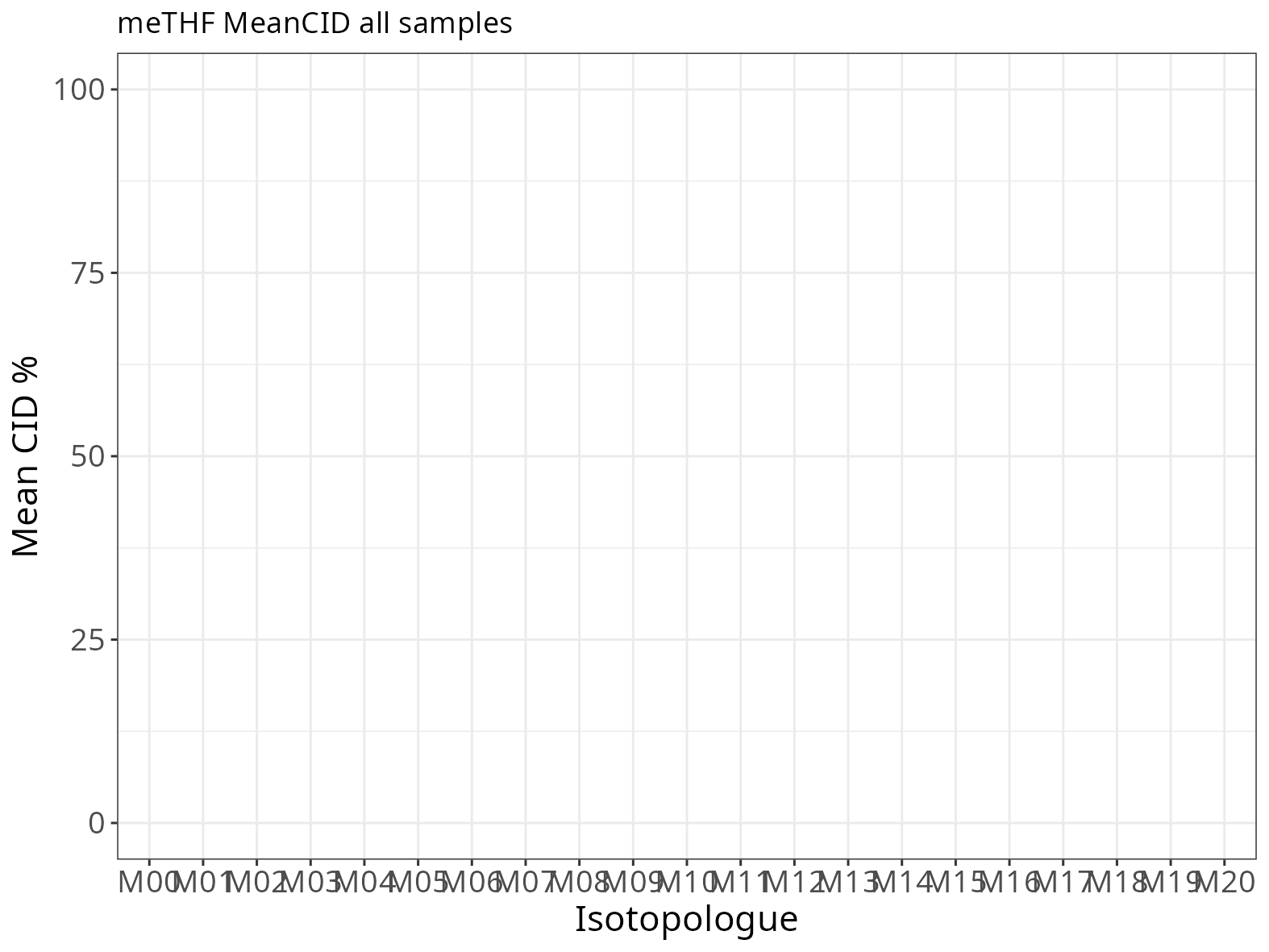

### CID_Folates pathway_mnTHF.png

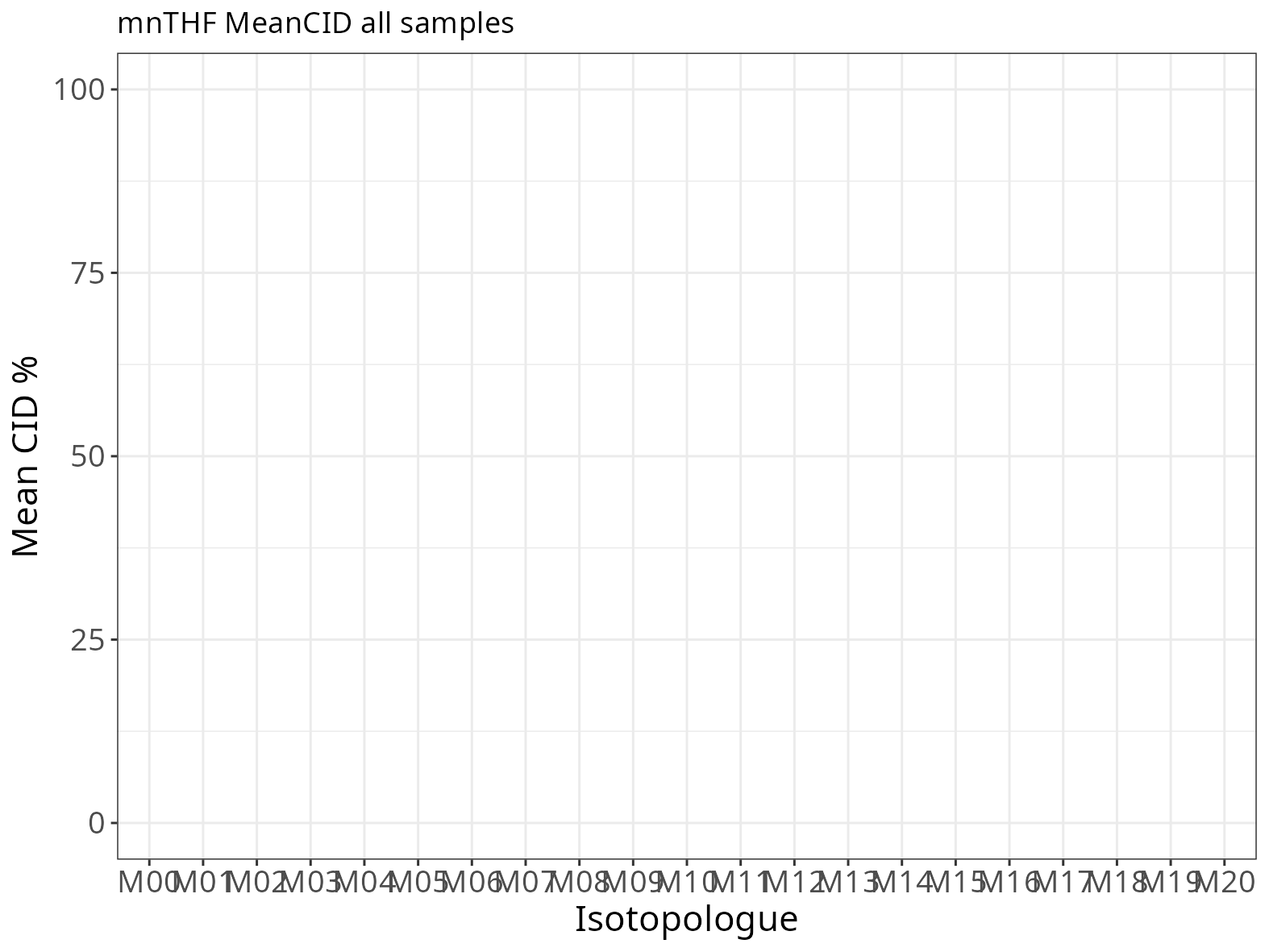

### CID_Folates pathway_THF.png

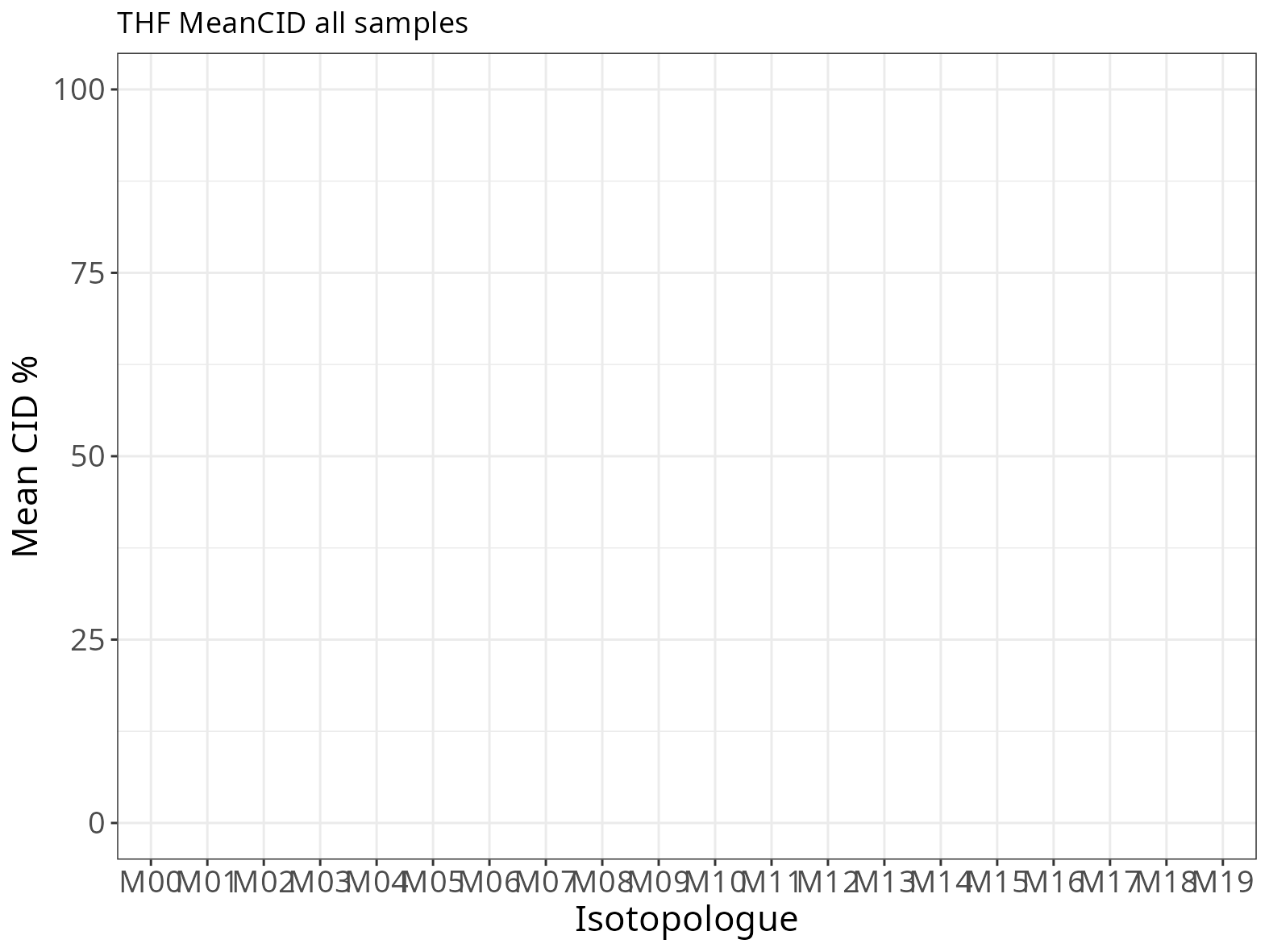

### CID_Met Cycle_CSH.png

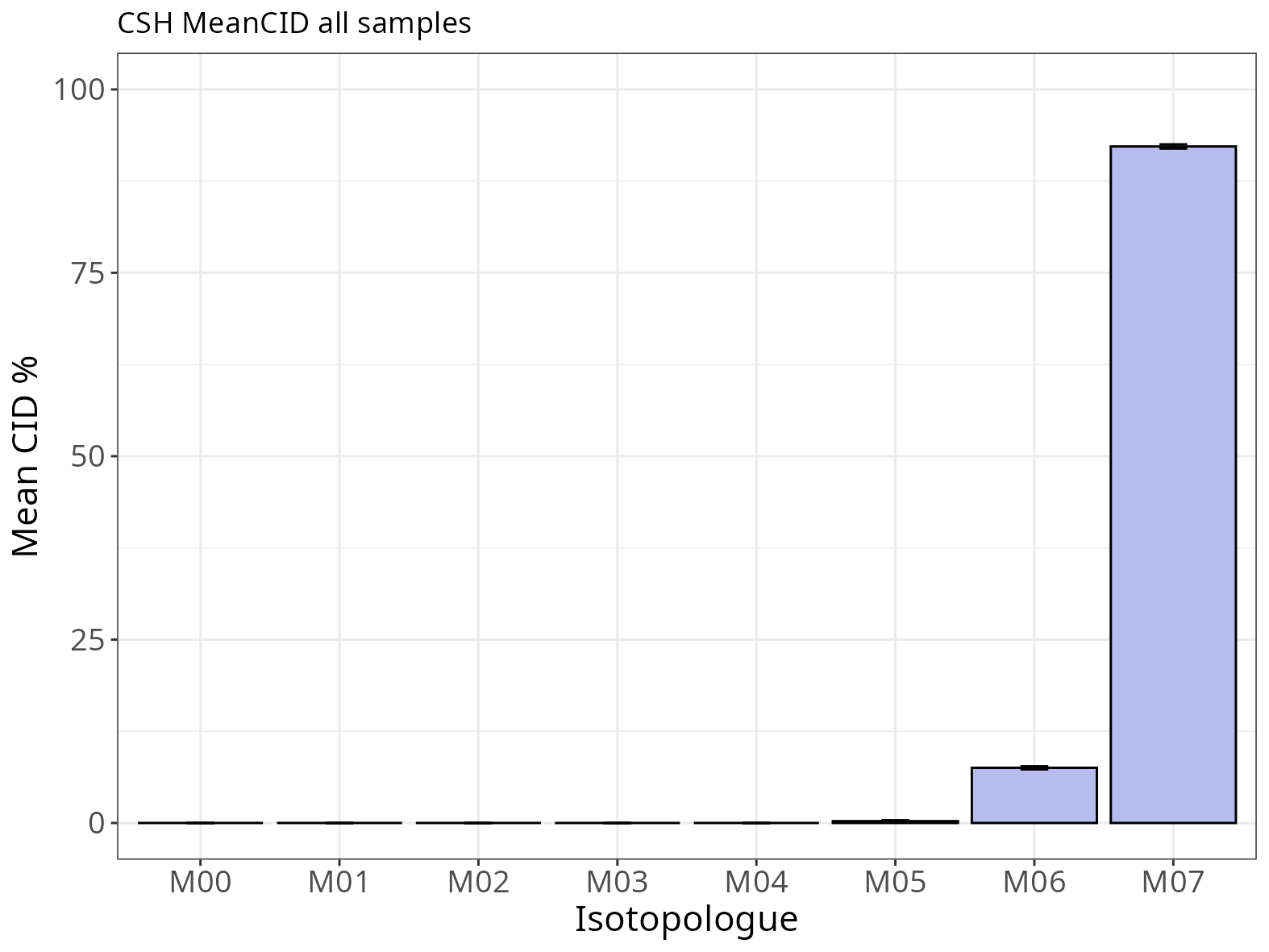

### CID_Met Cycle_GSH.png

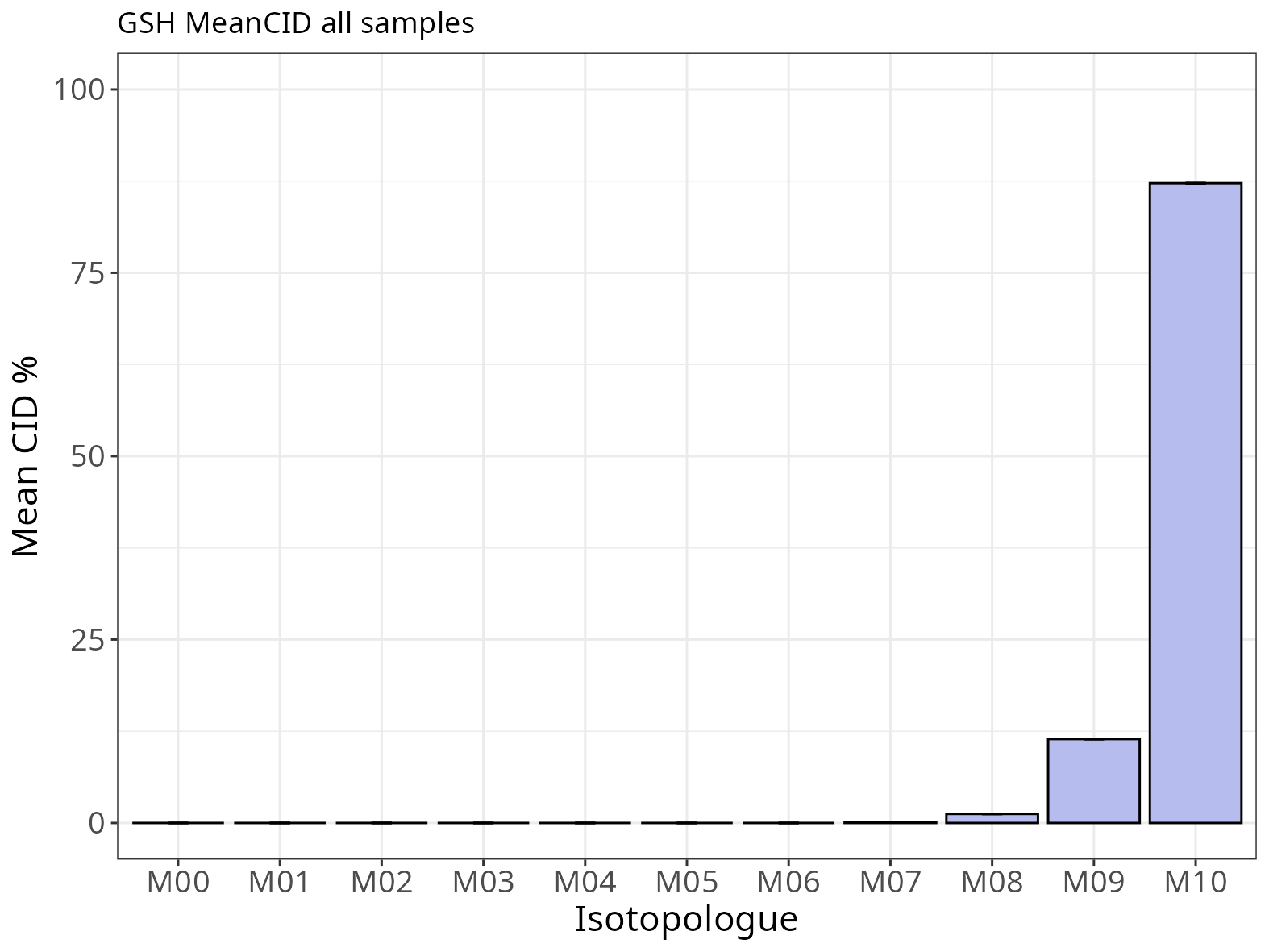

### CID_Met Cycle_GSSG.png

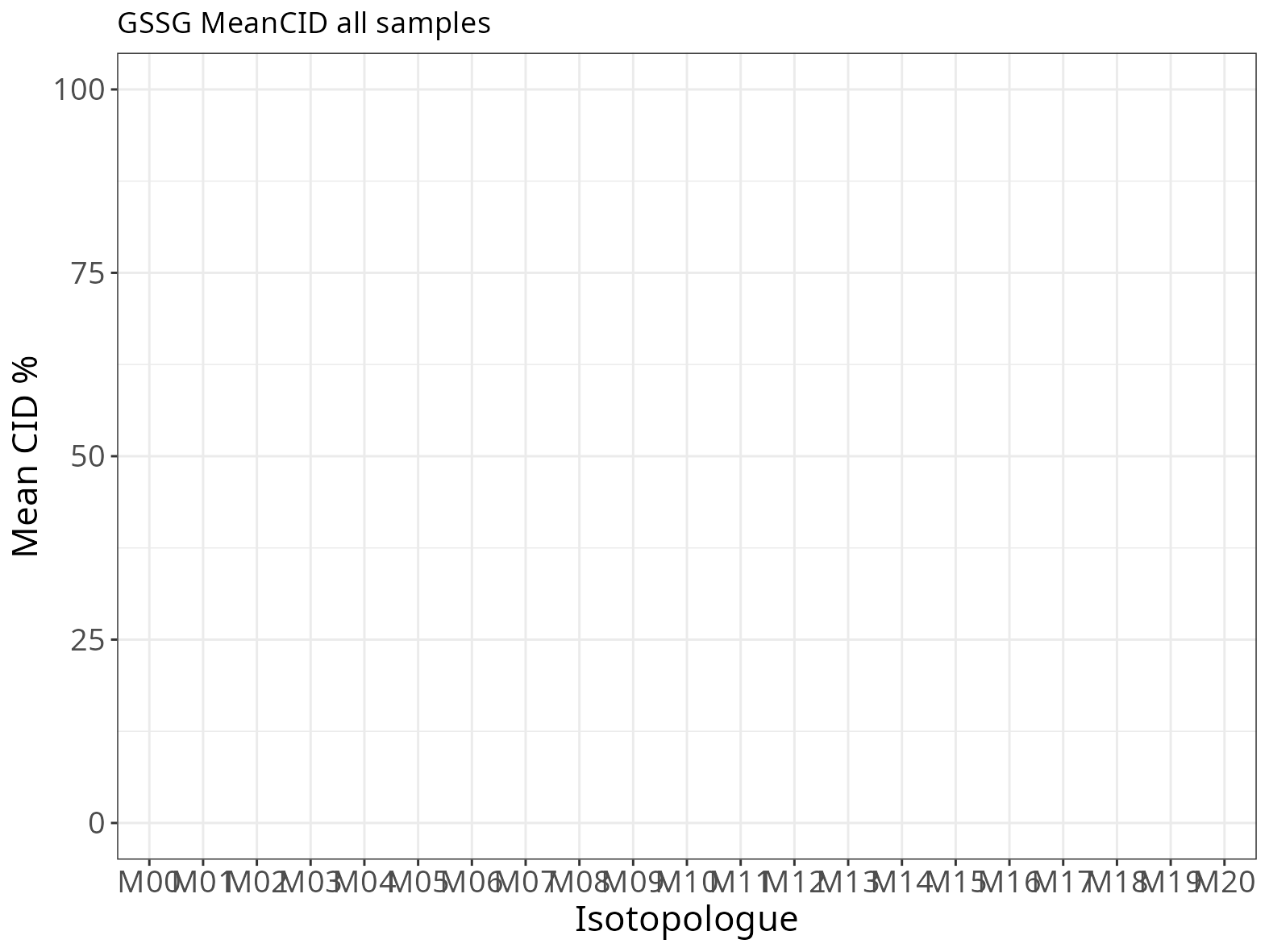

### CID_Met Cycle_HomoCys.png

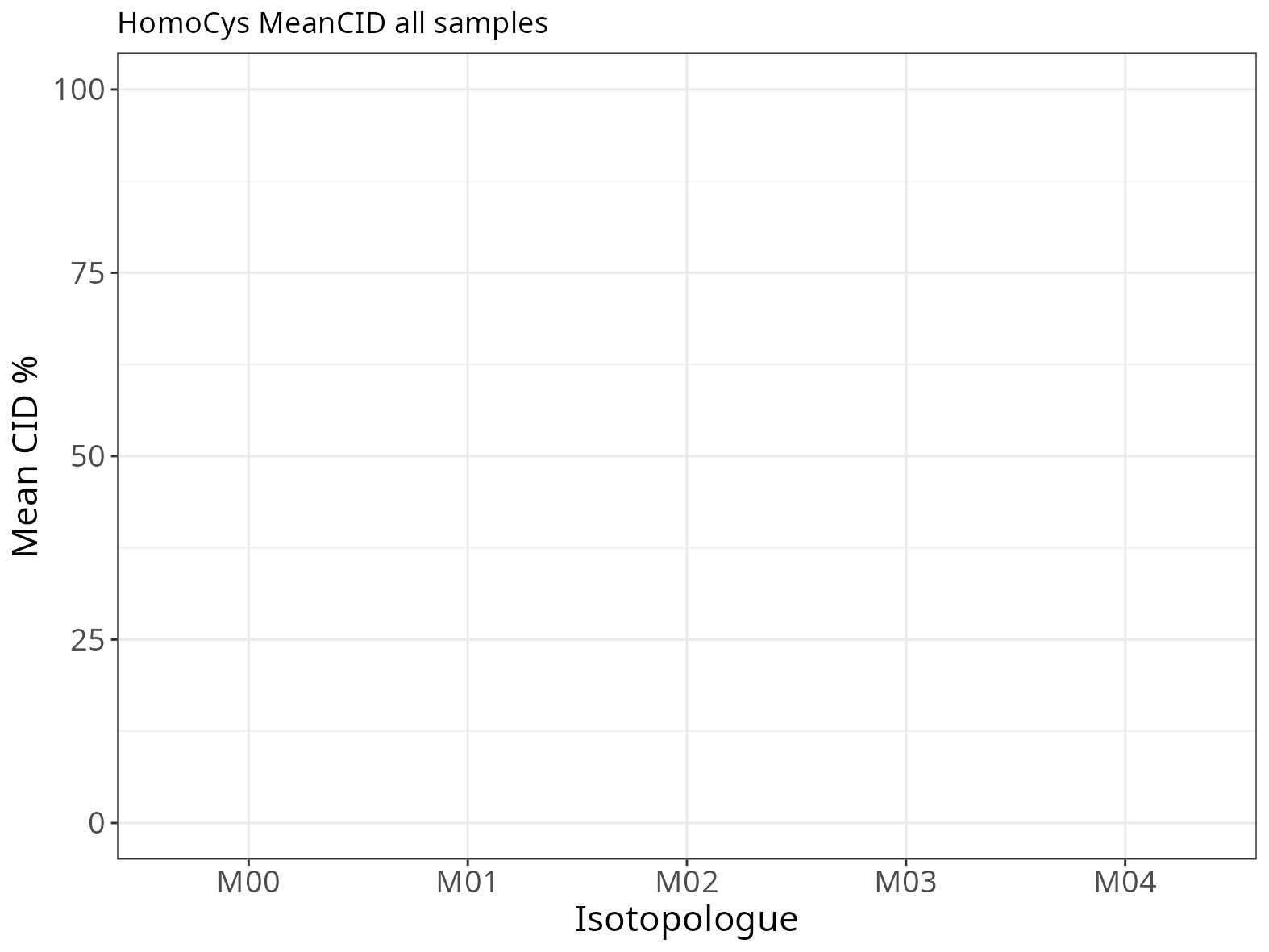

### CID_Met Cycle_Hypotaurine.png

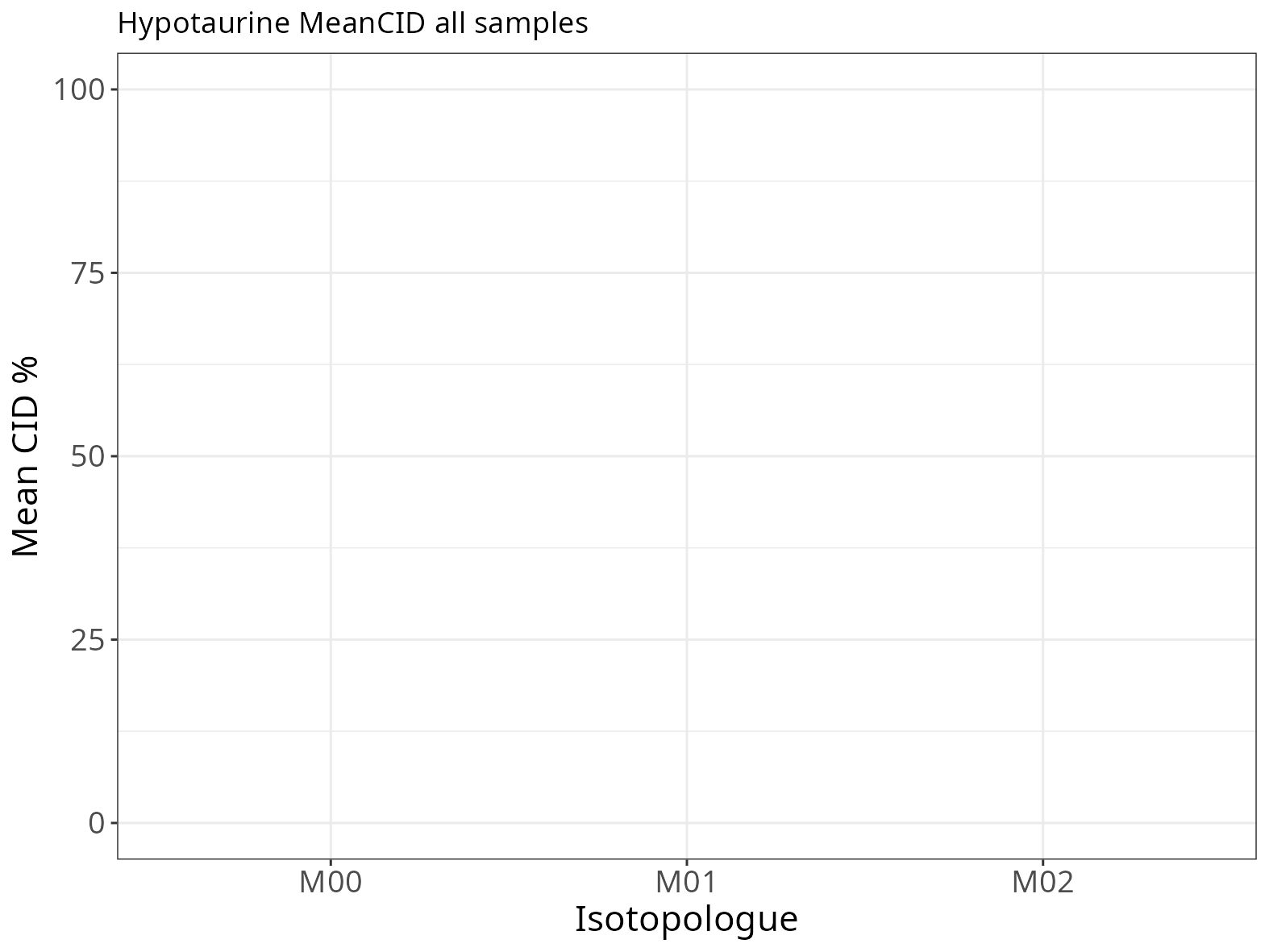

### CID_Met Cycle_SAH.png

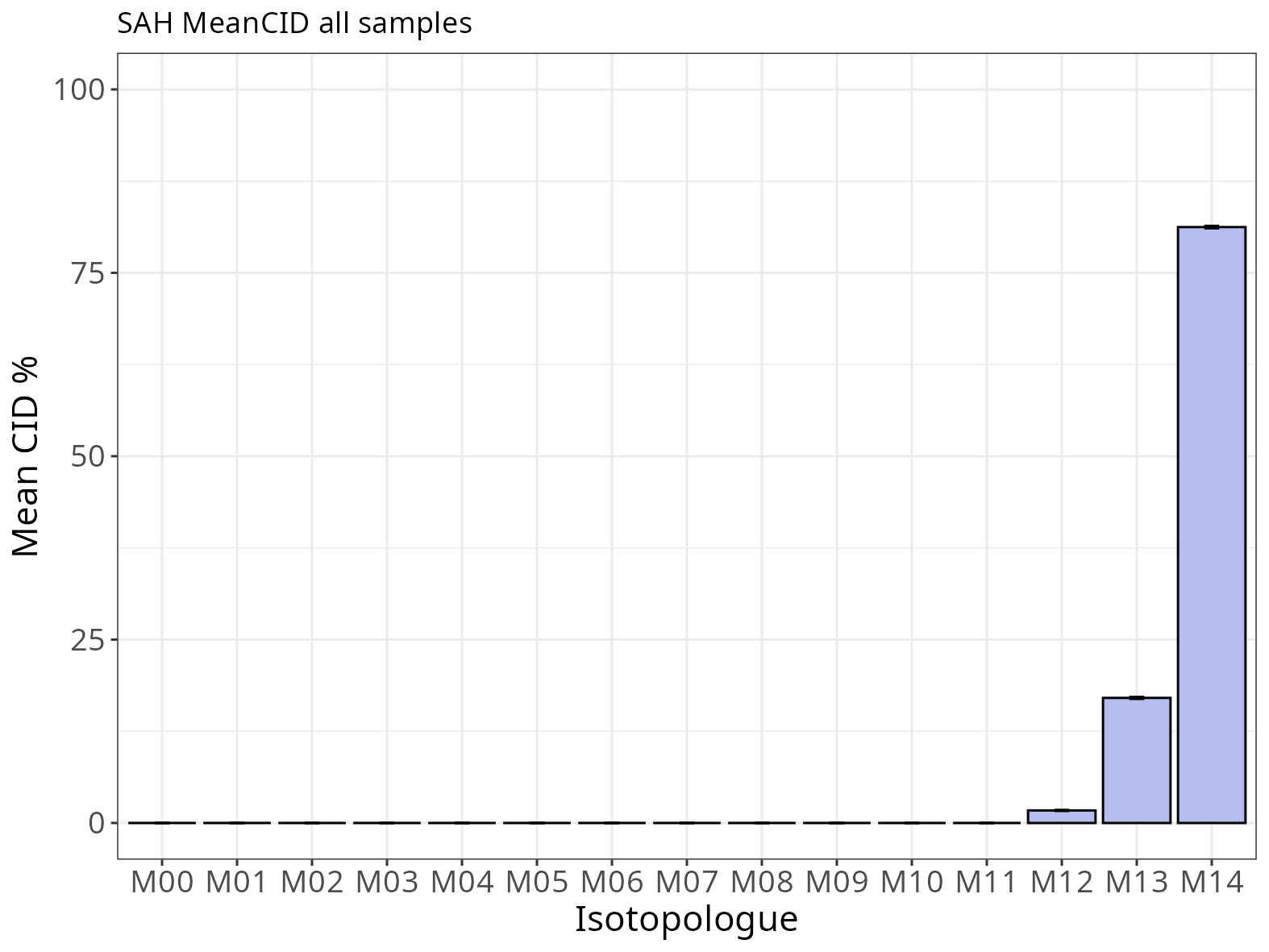

### CID_Met Cycle_Taurine.png

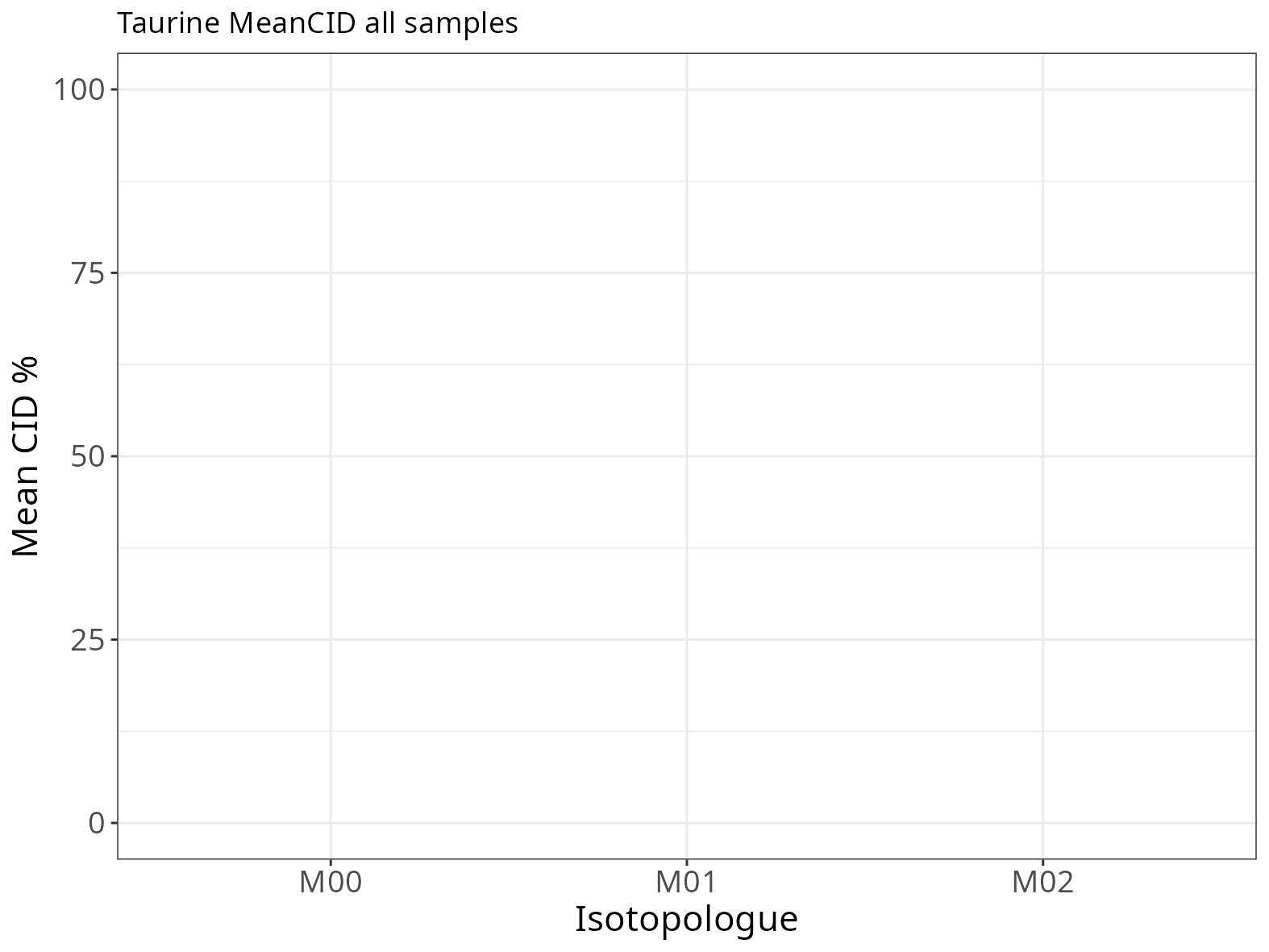

### CID_Others_Ribose.png

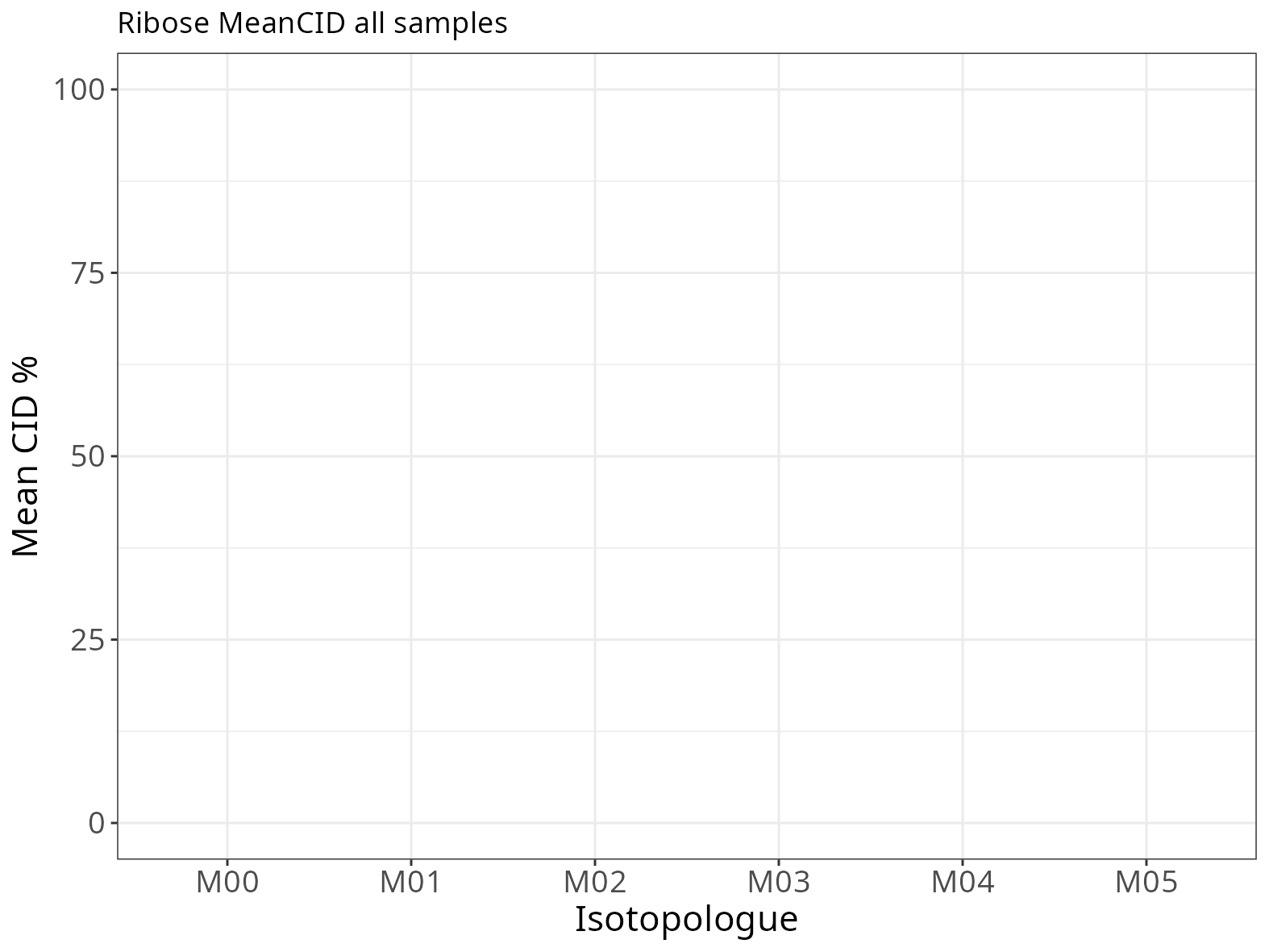

### CID_Polyamines_Cadaverine.png

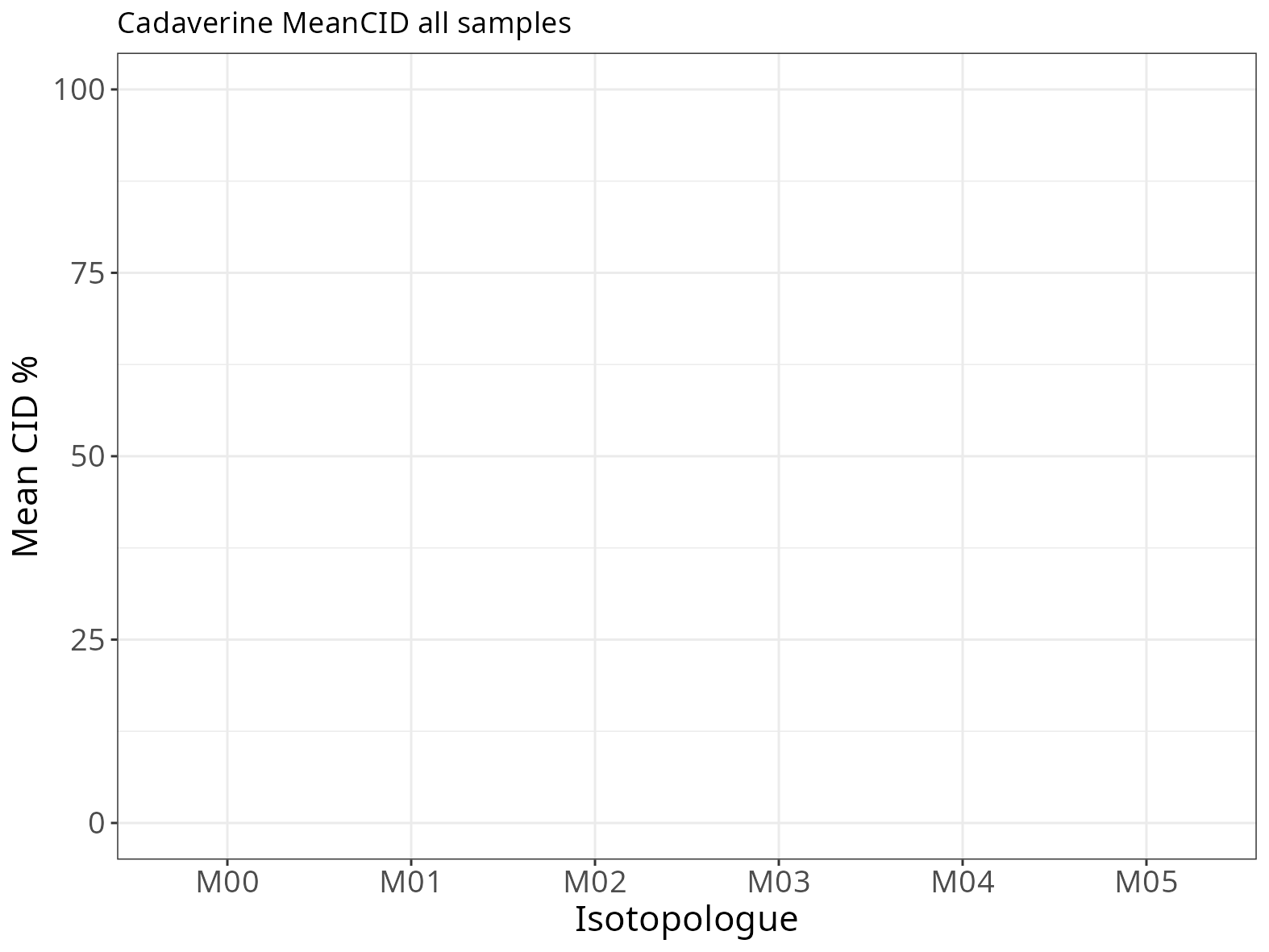

### CID_Polyamines_Putrescine.png

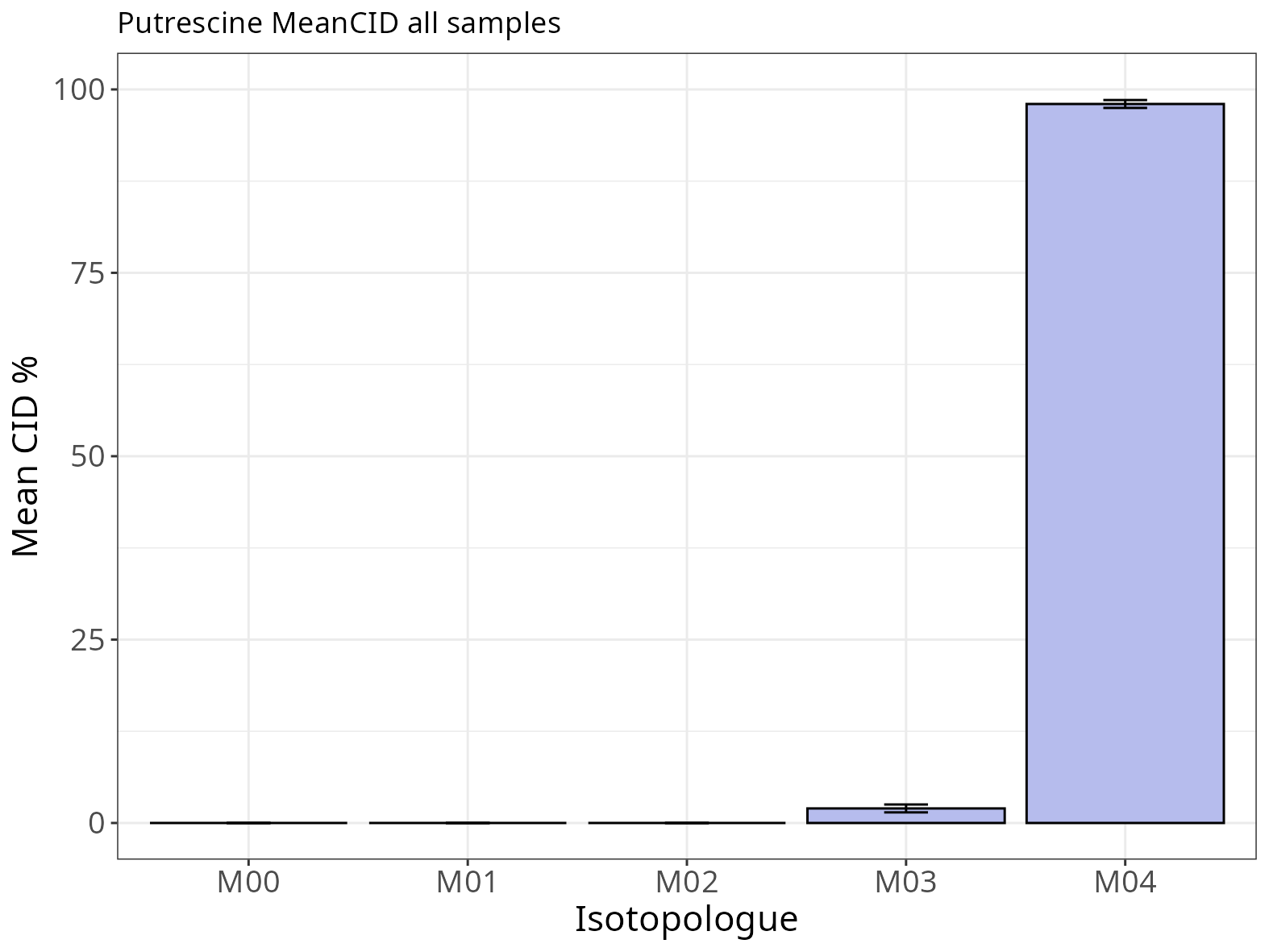

### CID_Polyamines_Spermidine.png

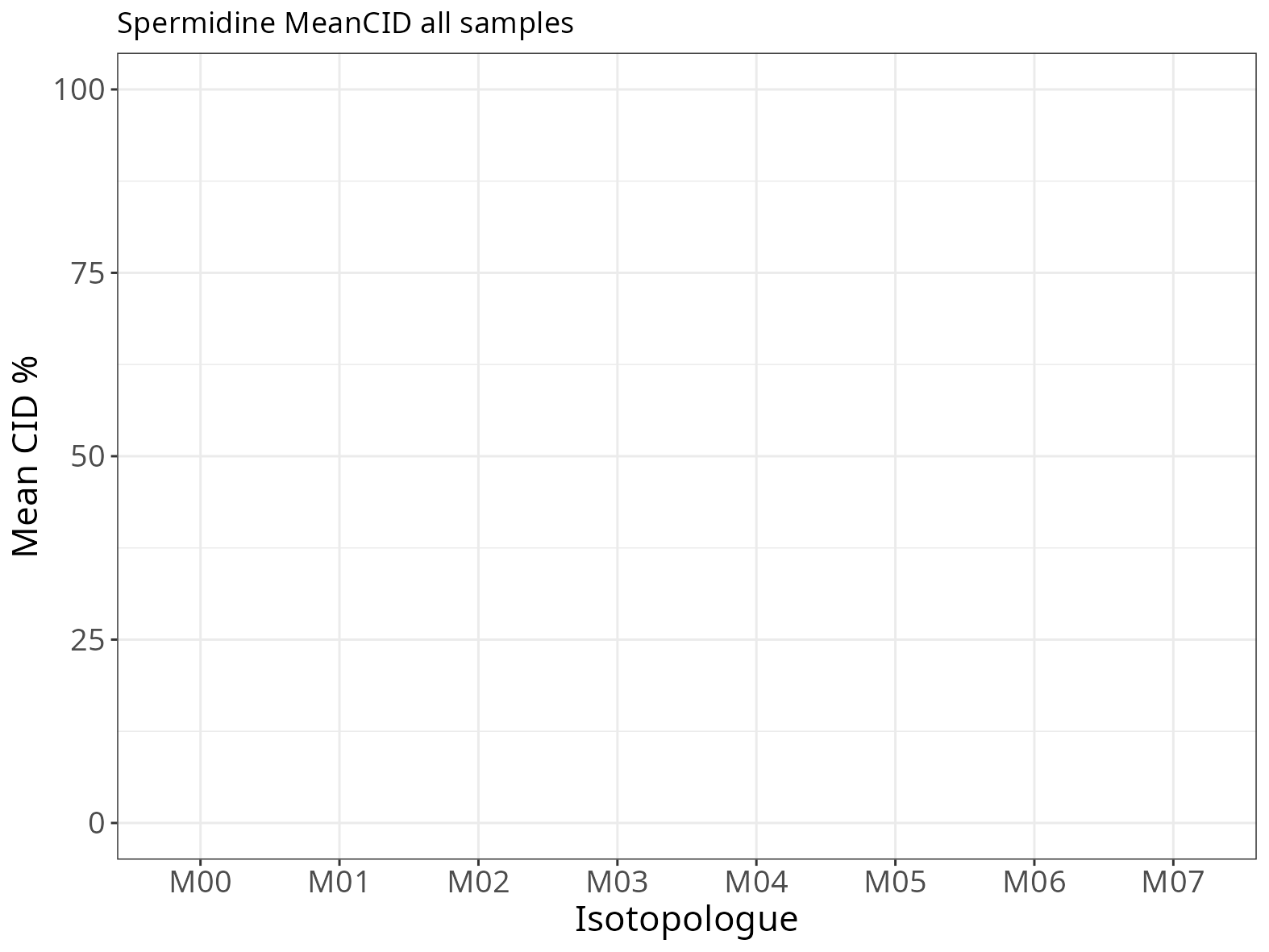

### CID_Polyamines_Spermine.png

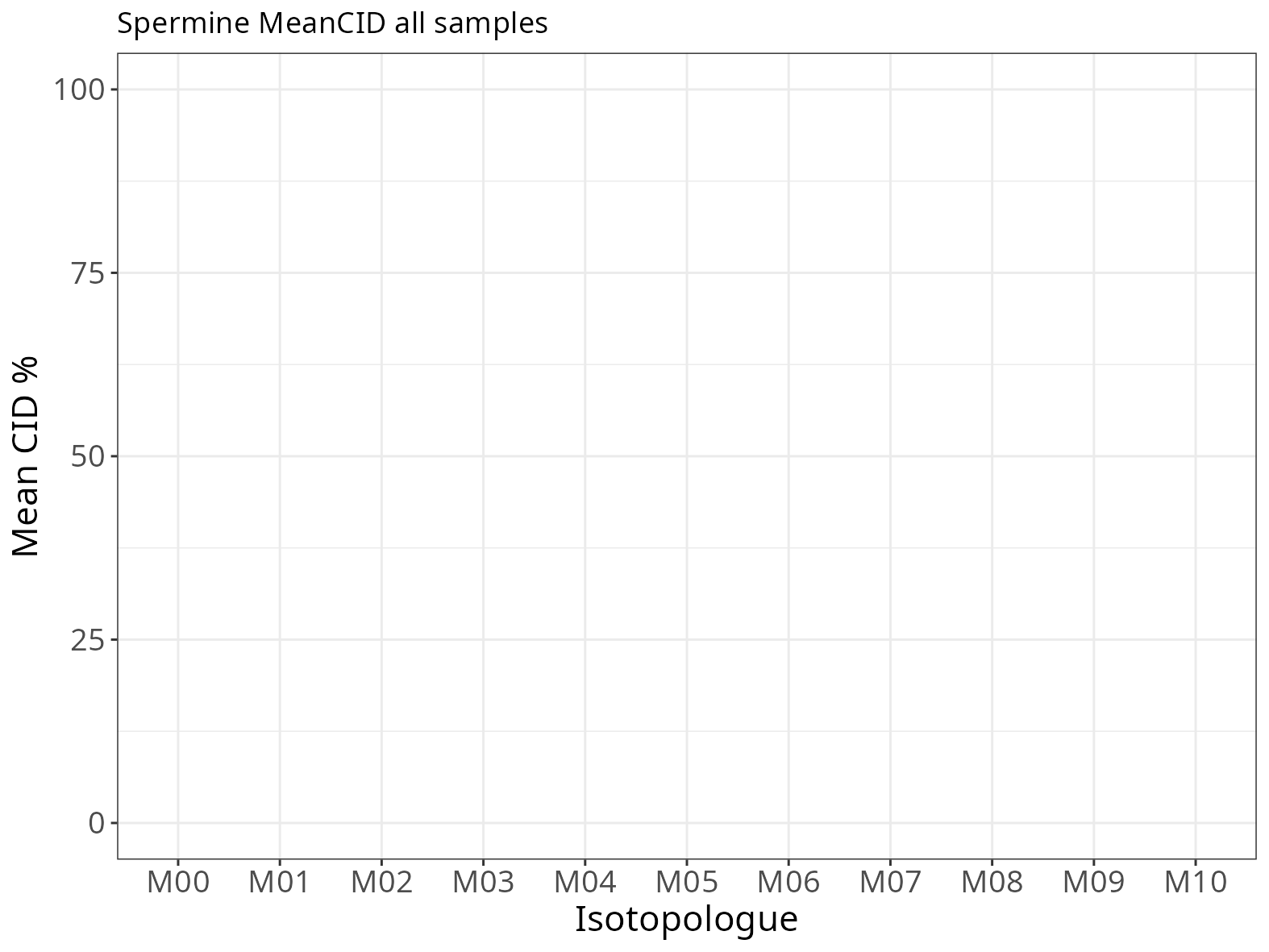

### CID_SN_dCMP.png

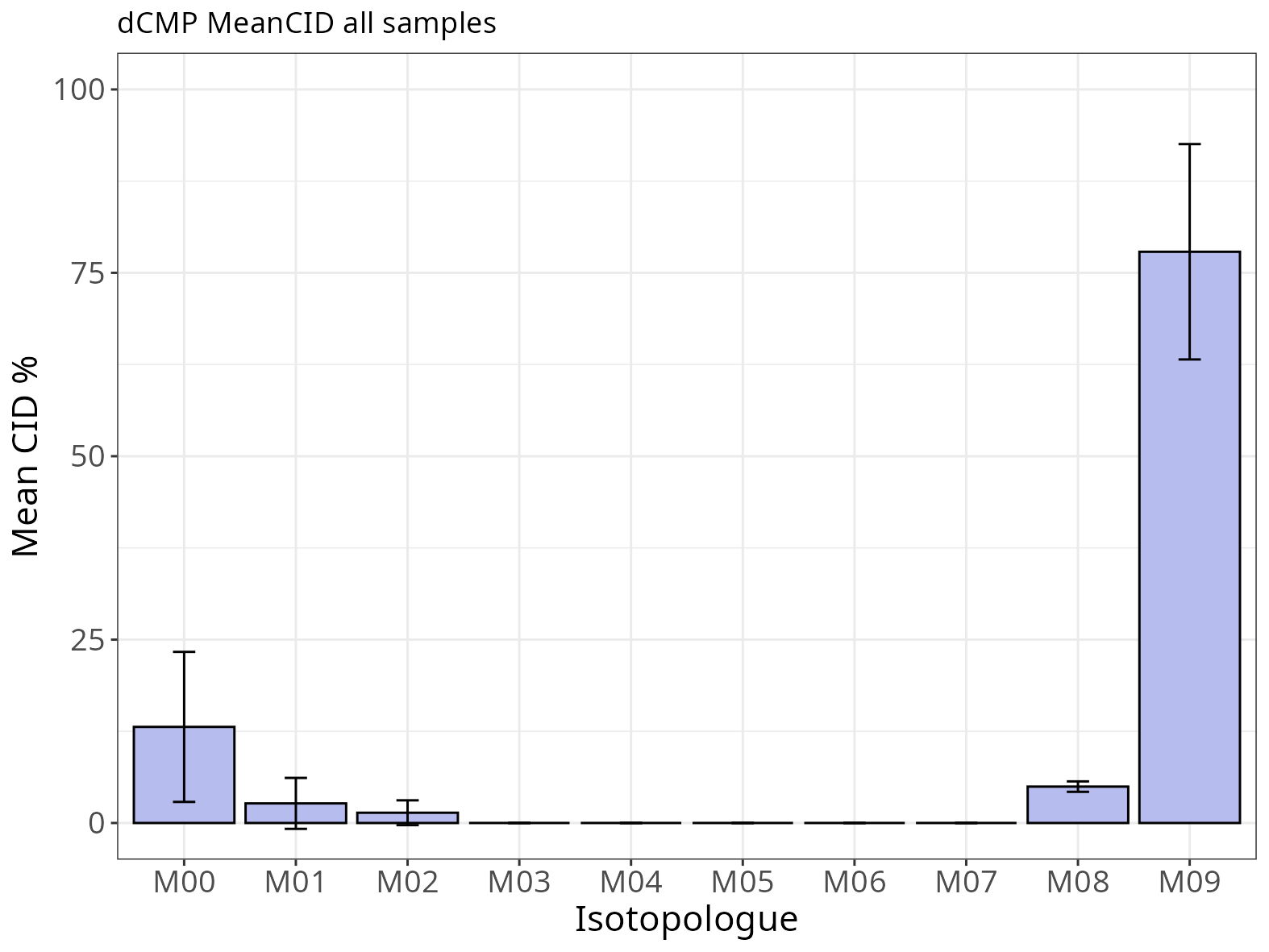
